# A Malignant Myofibroblast-Like Cell State Shared Across Sarcoma Histologies with Unique Functional Vulnerabilities

**DOI:** 10.64898/2026.12.01.769927

**Authors:** Maria Korah, Biren Reddy, Victoria E. Sanchez, Renceh A.B. Flojo, Angela Tabora, Rishik Bethi, Yongqi Wu, Kaylin A. Yip, James P. Agolia, John M. Lu, Amanda Gonçalves, Chia-Hsin Hsu, Rosyli F. Reveron-Thornton, Chuner Guo, Andrea E. Delitto, Peter Y. Xie, Beatrice J. Sun, Amanda R. Kirane, George A. Poultsides, Jeffrey A. Norton, Michael Januszyk, Matt van de Rijn, Byrne Lee, Gregory W. Charville, Maggie M. Lam, Michael T. Longaker, Deshka S. Foster, Daniel Delitto

## Abstract

Sarcomas comprise diverse histological subtypes, yet whether they share malignant cell states is unknown. We integrated high-resolution spatial transcriptomic profiles of 2.3 million cells from 30 tumor sections with single-cell RNA sequencing of 609,703 cells from 202 samples across 14 histologies. Cross-modal harmonization defined 16 cell states, including four myofibroblast-like states recurring across histologies of sarcoma and related mesenchymal neoplasms. One, LUM_SFRP2, had the morphology of benign fibroblastic stroma and separated from tumor clones by inferred copy number. The other three shared the tumor’s inferred copy number profile, including the 12q13-15 amplicon of liposarcoma. Compared with benign myofibroblasts, these malignant myofibroblast-like cells expressed proliferative rather than matrix and Wnt-modulating programs and occupied distinct tissue niches. Models trained on functional dependency screens nominated candidate vulnerabilities of these shared malignant states. Thus, sarcomas of distinct lineages converge on malignant myofibroblast-like states distinct from nonmalignant fibroblasts, revealing plasticity beyond histology-specific phenotypes.

**Visual abstract:** 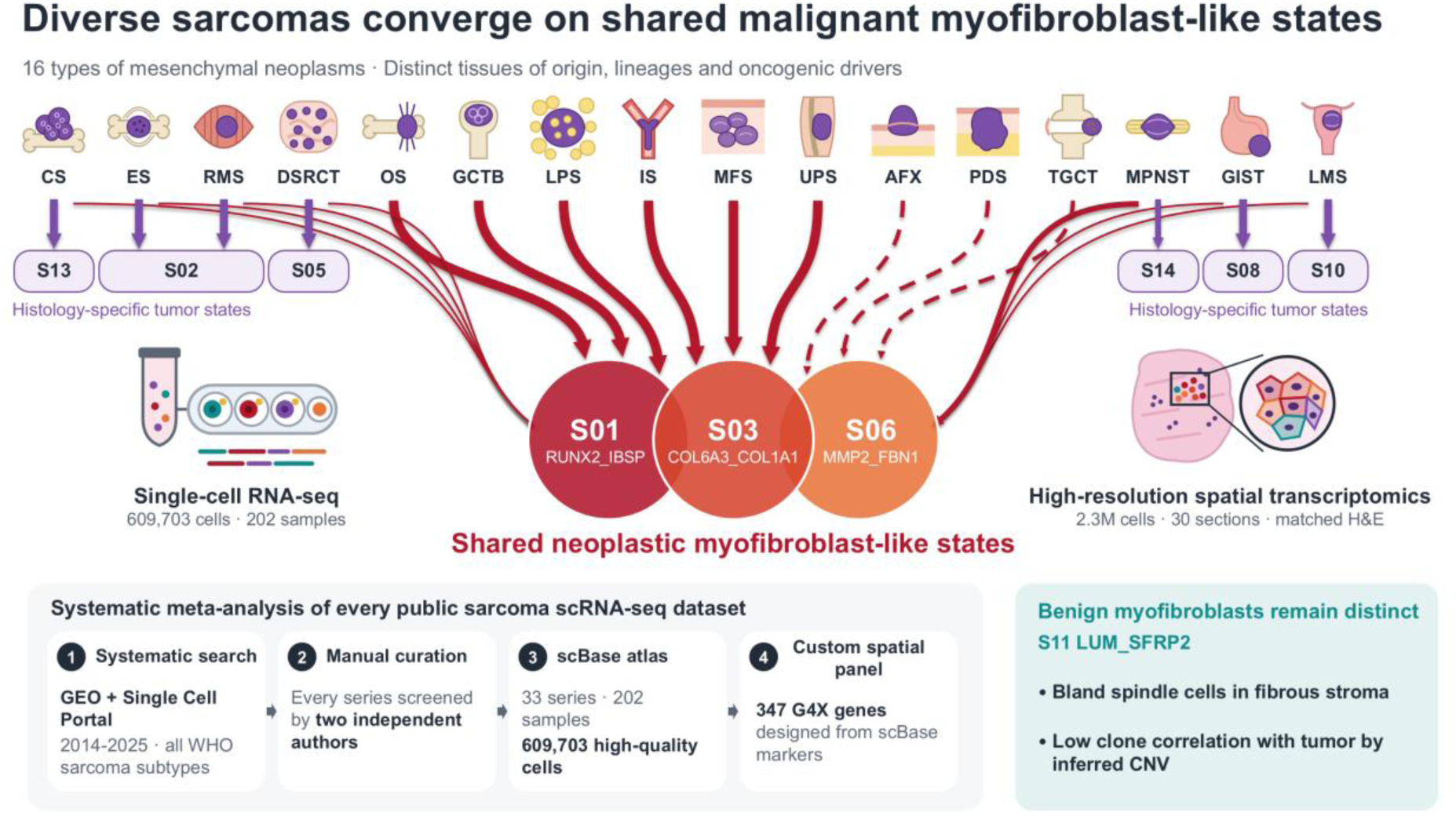

## Introduction

Sarcomas are malignant tumors of mesenchymal origin that encompass a large number of histological subtypes of soft tissue and bone. Each subtype is rare, biologically distinct and defined by its morphology, lineage and often a pathognomonic genetic alteration^1,2^. Broadly, sarcomas fall into translocation-driven tumors with simple karyotypes, such as Ewing sarcoma, desmoplastic small round cell tumor (DSRCT) and alveolar rhabdomyosarcoma, and tumors with complex or amplification-driven genomes^3–5^, such as leiomyosarcoma, undifferentiated pleomorphic sarcoma (UPS), myxofibrosarcoma, well-differentiated or dedifferentiated liposarcoma, the latter defined by amplification of 12q13-15 encompassing MDM2 and CDK4. This diversity, coupled with the rarity of individual subtypes, complicates the identification of shared biological mechanisms that could be therapeutically targeted across sarcomas, irrespective of histology^2^.

Single-cell RNA sequencing (scRNA-seq) has resolved malignant cell states and microenvironments in individual sarcoma types, including synovial sarcoma^6^, Ewing sarcoma^7^, osteosarcoma^8^, rhabdomyosarcoma^9,10^ and dedifferentiated liposarcoma^11^. Microenvironmental cell states have been associated with clinical outcomes in UPS and leiomyosarcoma^12^. Pan-cancer analyses of carcinomas, gliomas and melanomas have demonstrated malignant cells across tumor types that recur in a limited set of transcriptional states, including mesenchymal and partial epithelial-mesenchymal transition (EMT) programs^13–15^. Whether sarcomas, which already arise from mesenchymal lineages, share malignant transcriptional states across histologies has yet to be examined systematically.

A central difficulty in mesenchymal tumors is the distinction between malignant cells and fibroblasts of the tumor stroma. In carcinomas, malignant cells are recognized by their epithelial identity, and fibroblast-like cells are generally assigned to the cancer-associated fibroblast (CAF) compartment^16–18^. Fibroblasts across tissues and tumors converge on a small number of activated, myofibroblast-like programs characterized by collagen, fibronectin and matrix-remodeling genes^18–20^. Sarcoma cells, however, frequently express these same programs, such that transcriptional identity alone cannot separate malignant from stromal cells. Inference of copy number variation (CNV) from high-quality expression profiles offers a lineage-independent line of evidence. Cells that share the tumor’s clonal copy number profile may be categorized as a malignant clone^21–23^, and spatial transcriptomic analysis can place transcriptionally defined states within the context of tissue architecture and routine histology^24^.

Here we combined a scRNA-seq atlas spanning 14 histologies of sarcoma and related mesenchymal neoplasms with high-resolution spatial transcriptomic analysis of 30 sections from 15 histologies with matched hematoxylin and eosin (H&E) staining. A consensus harmonization across modalities defined 16 cell states represented in both data types, including four myofibroblast-like states that draw cells from most histologies. Using morphology with CNV inference calibrated against held-out nonmalignant reference cells and a known clonal amplification, we distinguish a benign myofibroblast state from three malignant myofibroblast-like states, describe the programs and tissue neighborhoods that separate them, and nominate candidate functional dependencies of these states. In addition to malignant sarcomas, both cohorts include mesenchymal neoplasms that are not classified as malignant: tenosynovial giant cell tumor and giant cell tumor of bone, which are benign or locally aggressive, and atypical fibroxanthoma, a superficial dermal neoplasm with generally indolent behavior that is closely related to pleomorphic dermal sarcoma. For brevity, we refer to all entities as histologies and reserve the term malignant for cell states supported by copy number evidence.

## Results

### A multidimensional atlas of human sarcoma

To define cell states shared across sarcoma histologies, we systematically compiled and annotated all publicly available scRNA-seq datasets of human sarcomas. The datasets were organized into a resource called scBase, comprising 202 tumor samples from 33 Gene Expression Omnibus (GEO) series, each with an associated publication (**Supplementary Table 1**). The samples span 14 histologies, from osteosarcoma (OS, 34 samples), malignant peripheral nerve sheath tumor (MPNST, 29), rhabdomyosarcoma (RMS, 28) and liposarcoma (LPS, 28) to rarer entities such as desmoplastic small round cell tumor (DSRCT, 11), intimal sarcoma (IS, 3) and myxofibrosarcoma (MFS, 2). The other histologies are chondrosarcoma (CS), Ewing sarcoma (ES), giant cell tumor of bone (GCTB), gastrointestinal stromal tumor (GIST), leiomyosarcoma (LMS), tenosynovial giant cell tumor (TGCT) and undifferentiated pleomorphic sarcoma (UPS) (**Fig. 1a**). GCTB and TGCT are classified by the World Health Organization as intermediate (locally aggressive) or benign neoplasms rather than sarcomas. We include them as mesenchymal tumors with prominent stromal compartments and do not interpret these cells as malignant. Each sample’s count matrix was mapped to a common 38,584-gene reference and filtered with uniform thresholds (at least 5,000 unique molecular identifiers (UMIs), 500 detected genes and less than 10% mitochondrial reads per cell), leaving 609,703 high-quality cells of 1,961,996 cells (458,551 single-cell and 151,152 single-nucleus profiles; **Extended Data Fig. 1a**). In parallel, we profiled 30 tumor sections from 15 histologies, including atypical fibroxanthoma (AFX), a superficial dermal neoplasm with generally indolent behavior, and pleomorphic dermal sarcoma (PDS), which are not represented in scBase (13 histologies were profiled in both modalities, LPS only by scRNA-seq; 16 histologies in total), by G4X spatial transcriptomic analysis with a custom sarcoma-specific 347-gene panel and H&E staining of the same section. After segmentation with proseg^25^ and filtering on transcript counts and cell area, the spatial data comprised 2,324,891 cells (median 158 transcripts and 44 genes per cell; **Extended Data Fig. 1b**).

**Fig. 1:**
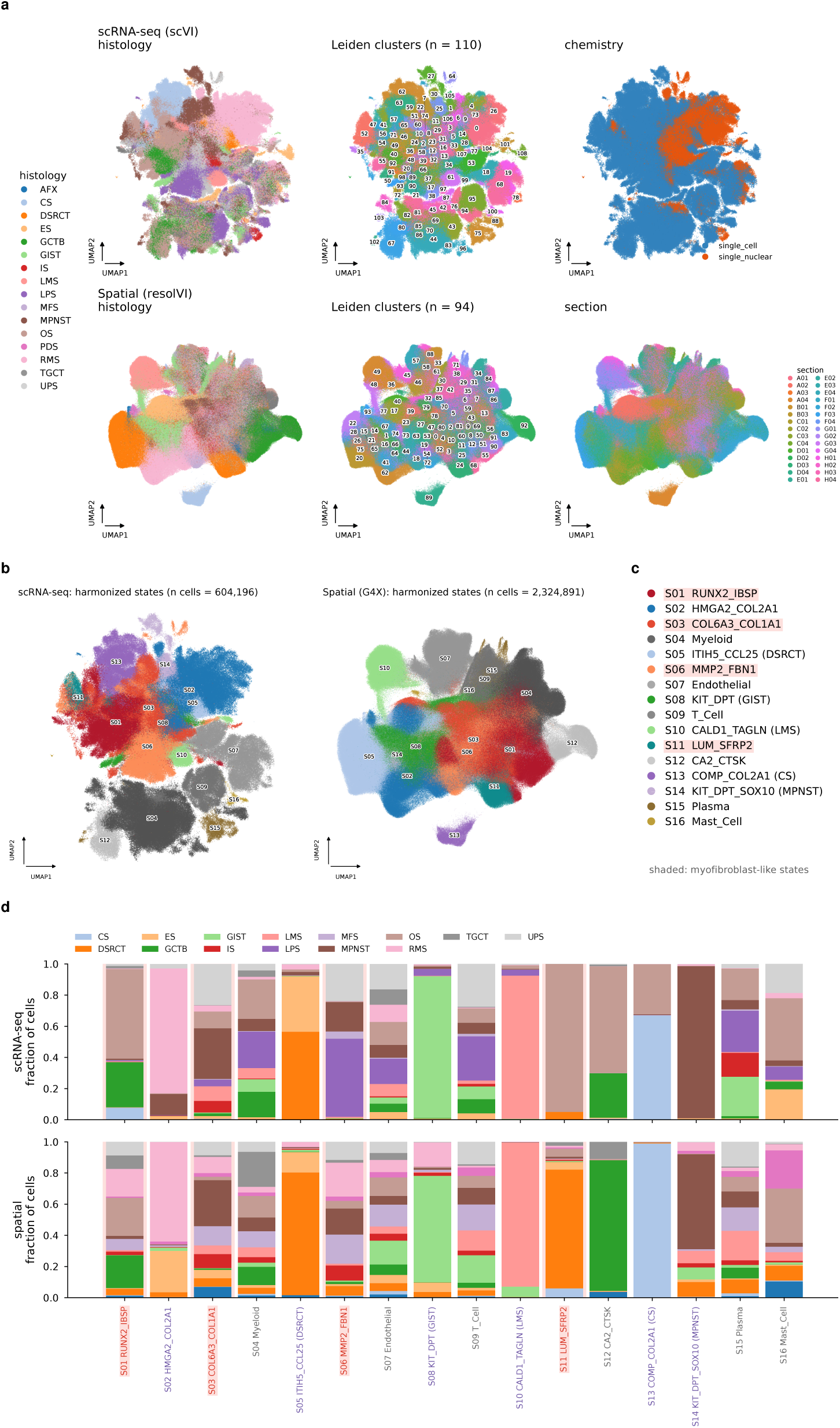
A multidimensional sarcoma atlas and consensus harmonized cell states. **a**, UMAP embeddings of 609,703 scRNA-seq cells (top) and 2,324,891 G4X spatial cells (bottom), colored by histology, Leiden cluster (scRNA-seq, 110 clusters, resolution 2; spatial, 94 clusters, resolution 5) and chemistry (single-cell versus single-nucleus) or section (spatial). Leiden clusters are mixed across samples (median 59 samples and 10 histologies per scRNA-seq cluster; 29 sections and 15 histologies per spatial cluster). **b**, The same embeddings colored by consensus harmonized state (scRNA-seq, n = 604,196 cells). Clusters of both modalities were linked by reciprocal classifiers on the 347 shared genes. **c**, State key in numbered order; shading marks the four myofibroblast-like states. **d**, Histology composition of each state in scRNA-seq (top) and spatial transcriptomic analysis (bottom). Myofibroblast-like states draw cells from many histologies, while tumor states are largely histology-specific. TGCT, GCTB and AFX are benign, locally aggressive or low-grade neoplasms rather than sarcomas.

We integrated each modality separately, using scVI^26,27^ for scRNA-seq and resolVI^28^ for the spatial data. resolVI models each cell’s counts as a mixture of its own expression with background and spillover from neighboring cells, which reduces the influence of segmentation errors on the latent space^28^. Leiden clustering^29^ yielded 110 scRNA-seq and 94 spatial clusters (**Fig. 1a**). Clusters were well mixed across samples: the median scRNA-seq cluster contained cells from 59 samples and 10 histologies, and the median spatial cluster contained cells from 29 sections and 15 histologies. Single-cell and single-nucleus profiles were also intermixed. Integration therefore did not simply recover sample identity.

### Consensus harmonization defines 16 cell states represented in both modalities

We next linked the Leiden clusters of the two modalities on the 347 genes they share (**Fig. 1b**). Reciprocal multinomial logistic regression classifiers, each trained on the clusters of one modality and applied to the cells of the other, scored each pair of clusters by the geometric mean of the two directional assignment fractions. A pair therefore scored highly only when each modality recognized the other’s cluster. Clusters were grouped by Leiden community detection on the resulting cross-modal graph. Because single runs depended on the random seed, mainly for mesenchymal and tumor clusters (adjusted Rand index (ARI) to the final states, 0.63-0.77), we repeated the grouping with ten random seeds and combined the runs by average-linkage hierarchical clustering of the clusters’ co-association (the fraction of runs in which two clusters shared a state), so that clusters were joined when they shared a state in more than 30% of runs on average (**Fig. 1b**). Clusters that formed modality-specific groups were assigned to the shared state predicted for at least 25% of their cells by the classifier trained on the other modality. Only scRNA-seq erythrocyte and epithelial clusters, which have no counterpart in the sarcoma spatial data, were excluded (5,507 cells, 0.9% of scRNA-seq cells), leaving 604,196 high-quality scRNA-seq cells.

This procedure produced 16 harmonized states, all containing cells of both modalities (**Fig. 1b,c**). Fifteen states met our criterion for a shared state, while the GIST state S08 KIT_DPT fell just below it, reflecting the small number of GIST samples in the scRNA-seq atlas. The states comprised histology-specific tumor states, immune, endothelial and osteoclast-like states, and four myofibroblast-like states: S01 RUNX2_IBSP, S03 COL6A3_COL1A1, S06 MMP2_FBN1 and S11 LUM_SFRP2. Tumor states were largely confined to a single histology, as expected from their defining programs (e.g. SOX10 in MPNST, MYH11 and DES in LMS, KIT and ANO1 in GIST, and COL2A1 and COMP in CS). In contrast, the myofibroblast-like states drew cells from many histologies in both modalities (**Fig. 1d**) and expressed a shared extracellular matrix program (COL1A1, COL6A3, FN1, POSTN, MMP2, FBN1 and LUM; **Extended Data Fig. 2**) resembling the activated fibroblast programs described across non-neoplastic tissues and carcinomas^18–20^. S01 RUNX2_IBSP additionally expressed the osteoblastic genes RUNX2, IBSP and SPP1, which was most frequent in OS and GCTB (in GCTB, the neoplastic cells are H3-3A G34-mutant osteoblast-like stromal cells^30^) but present across histologies. S11 LUM_SFRP2 was restricted to clusters in which at least 80% of cells were annotated as LUM_SFRP2 fibroblasts. In the spatial data, this cluster was dominated by the desmoplastic stroma of DSRCT, a translocation-driven tumor characterized by nests of small round cells embedded in abundant desmoplastic stroma^31^.

### Harmonized states correspond across modalities and in tissue

To test whether the harmonized states describe the same cells in both modalities, we compared positions in the embeddings to expression profiles. An orthogonal Procrustes similarity transform^32^ aligning the spatial to the scRNA-seq embedding on state centroids placed corresponding states close together (**Fig. 2a**). As this transform is fitted on the same centroids, the alignment shows that the states can be laid out consistently but does not by itself test correspondence. Consistent with the cross-modal assignments, the mean expression profile of each of the 16 states over the 347 shared genes correlated best with its own counterpart in the other modality (**Fig. 2b**), including the four myofibroblast-like states (S01 Pearson *r* = 0.58, S03 *r* = 0.66, S06 *r* = 0.70 and S11 *r* = 0.74). Because these profiles are computed on the panel genes used for the harmonization, and the panel was partly designed from scBase markers, this is a measure of internal cross-modal consistency rather than independent validation; in scRNA-seq, S11 here comprises the DSRCT and OS cells retained as benign myofibroblasts (see below), whereas spatial S11 includes all histologies. Tissue morphology provides more orthogonal evidence.

**Fig. 2:**
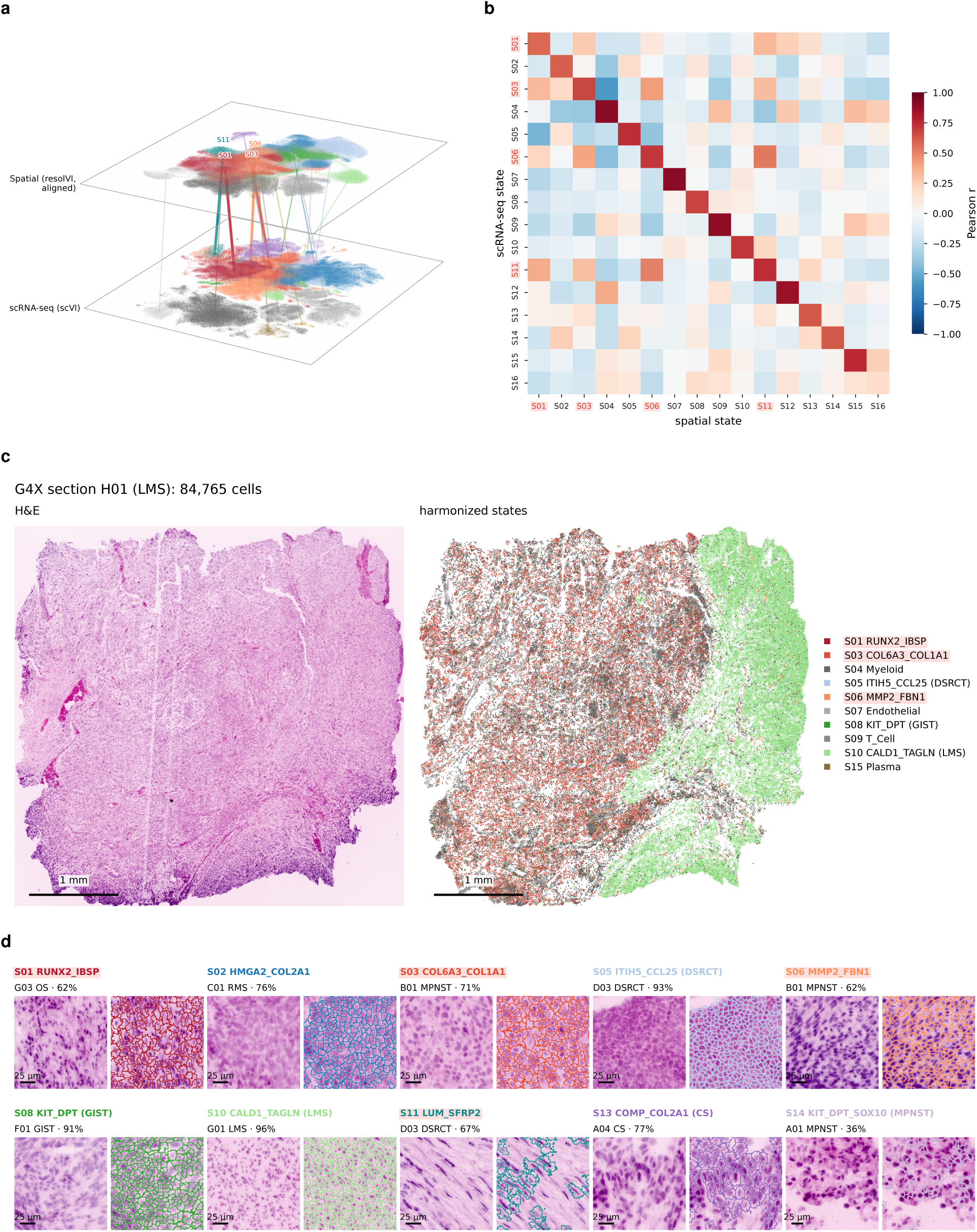
Harmonized states correspond across modalities and in tissue. **a**, The spatial UMAP (top plane) aligned to the scRNA-seq UMAP (bottom plane) by an orthogonal Procrustes similarity transform fitted on the median positions of the 16 states. Lines join each state’s two centroids; myofibroblast-like states are drawn thicker and labeled. **b**, Pearson correlation between each state’s mean expression profile in scRNA-seq (rows) and spatial data (columns) over the 347 shared genes (counts per 10^4^ on the panel genes, log1p, *z*-scored within modality). All 16 states are best matched by their own counterpart (myofibroblast-like states: S01, *r* = 0.58; S03, 0.66; S06, 0.70; S11, 0.74); the weakest match is the small mast cell state S16 (*r* = 0.18). **c**, G4X section H01 (LMS; 84,765 cells): low-resolution H&E (left) and cells colored by harmonized state (right). None of the windows in **d** lies in this section. Scale bars, 1 mm. **d**, For each myofibroblast-like and tumor state, the 150 µm × 150 µm window shown as full-resolution H&E (left of each pair) and with the proseg outlines of the state’s cells (right). Windows (state cells/all cells): S01, G03 OS (150/240); S02, C01 RMS (224/293); S03, B01 MPNST (154/216); S05, D03 DSRCT (340/367); S06, B01 MPNST (175/283); S08, F01 GIST (242/267); S10, G01 LMS (315/327); S13, A04 CS (104/135); S14, A01 MPNST (52/146; 200 µm); S11, D03 DSRCT (32/48). Scale bars, 25 µm.

Because every G4X cell is registered to its H&E-stained section, the harmonized states could also be placed on tissue morphology (**Fig. 2c,d** and **Extended Data Fig. 3**). Tumor states occupied large, mostly histology-specific territories, whereas myofibroblast-like states were present in most sections (**Extended Data Fig. 3a**). In the most heterogeneous section by state composition of the sections with at least 30,000 cells, a leiomyosarcoma (H01, 84,765 cells), the S10 CALD1_TAGLN tumor state bordered a region of S03 COL6A3_COL1A1 intermixed with myeloid cells, T cells and endothelial cells (**Fig. 2c**). For each myofibroblast-like and tumor state, we selected the window containing the most cells of that state (**Fig. 2d** and **Extended Data Fig. 3b**). The DSRCT state S05 formed sheets of closely packed small round cells, the LMS state S10 dispersed spindle-shaped nuclei and the CS state S13 large, pleomorphic nuclei. S11 LUM_SFRP2 lay in loose fibrous stroma with bland, elongated spindle-shaped nuclei, whereas S03 and S06 were densely cellular, with hyperchromatic, pleomorphic spindle-to-oval nuclei (**Fig. 2d** and **Extended Data Fig. 3b**).

### Copy number analysis supports a benign LUM_SFRP2 population

On morphology, S11 LUM_SFRP2 resembled benign fibroblastic stroma, whereas S01, S03 and S06 did not (**Fig. 2d**). We therefore asked whether inferred CNVs support this distinction (**Fig. 3a**). CNVs were inferred for each scRNA-seq sample with at least 50 reference cells (161 of 202 samples) against that sample’s own immune and endothelial cells^21,22^, half of which were held out as an empirical null. Each cell received a CNV score (mean absolute inferred copy number deviation) and a clone correlation with the sample’s tumor consensus: the mean CNV profile of its nonreference cells with CNV scores above the held-out 99th percentile. Clone correlations were used only in samples whose consensus contained at least 50 cells (139 of 202 samples) and all histologies were included (**Fig. 3b**). In histologies with a histology-specific transcriptional tumor state (CS, DSRCT, ES, GIST, LMS and RMS), the consensus was formed mainly by that state. In LPS, UPS, MFS, IS and OS, which have few such cells, it was formed mainly by the malignant myofibroblast-like states, and in MPNST by both. In GCTB, a locally aggressive tumor, it was also formed mainly by myofibroblast-like cells, which we regard as neoplastic rather than malignant (**Fig. 3c**).

**Fig. 3:**
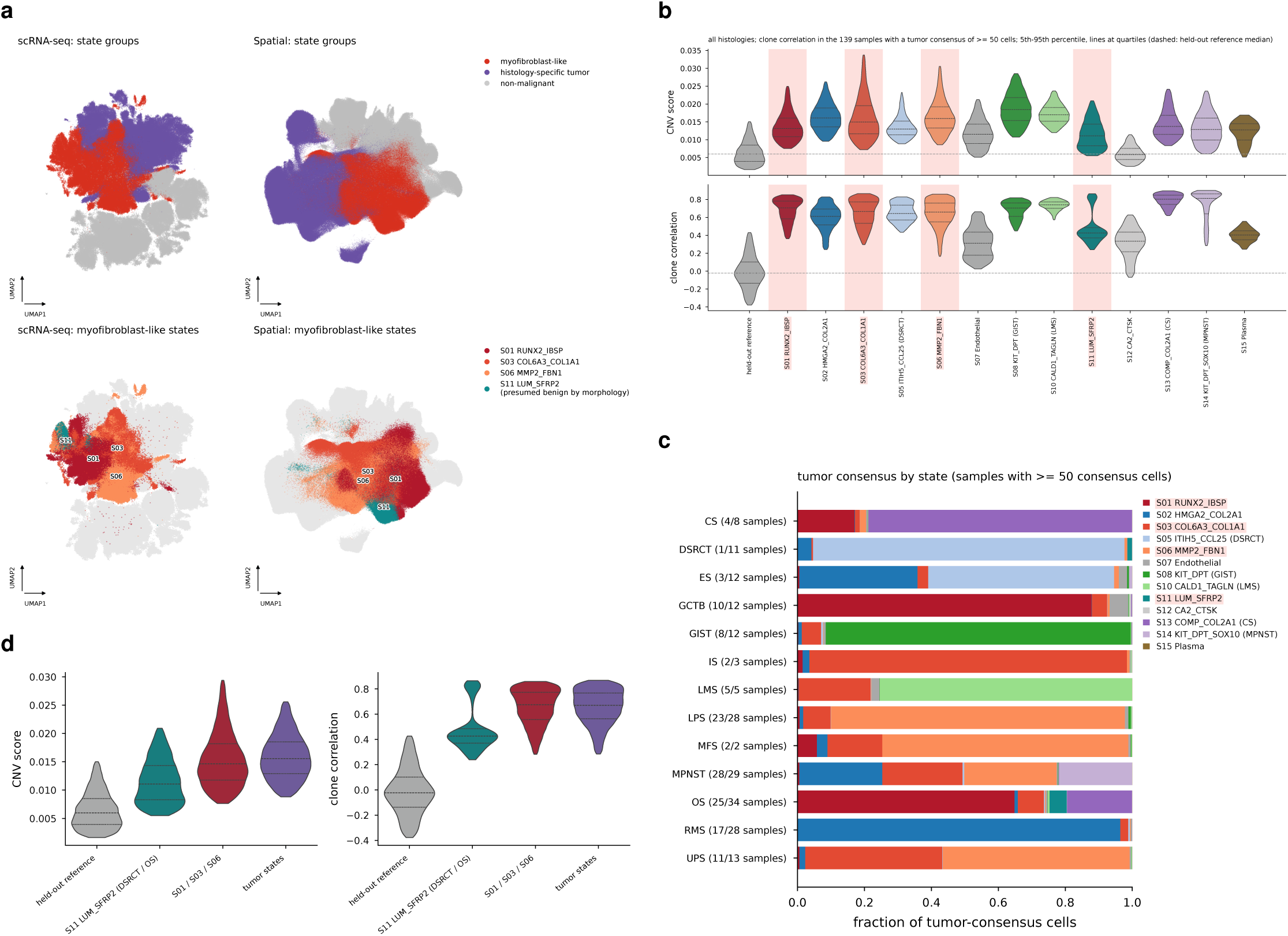
Copy number support for benign (S11) and malignant myofibroblast-like states. **a**, State groups (top) and the four myofibroblast-like states (bottom) in both modalities. S11 LUM_SFRP2 is presumed benign from its morphology; S01 RUNX2_IBSP, S03 COL6A3_COL1A1 and S06 MMP2_FBN1 are malignant myofibroblast-like states. **b**, inferCNV CNV score (top) and clone correlation (bottom) of the harmonized states, all histologies (violins, 5^th^-95th percentile; lines at quartiles). inferCNV was run per scRNA-seq sample with the sample’s own immune and endothelial cells as reference, half of which were held out as a null (held-out reference, left; dashed line, its median). The CNV score is the mean absolute inferred CNV; the clone correlation is the correlation of a cell’s CNV profile with the sample’s tumor consensus (mean profile of nonreference cells whose CNV score exceeds the held-out 99th percentile), used only in samples whose consensus has at least 50 cells (139 of 202 samples). Immune states are the reference cells and are not scored. **c**, Composition of the tumor consensus by harmonized state in each histology (label, qualifying/all samples). S11 makes up at most 5% of any histology’s consensus. **d**, CNV score and clone correlation of the held-out reference, benign myofibroblasts (S11; DSRCT and OS in scRNA-seq), the malignant myofibroblast-like states (S01, S03 and S06) and tumor state cells for all histologies. Median clone correlation: held-out reference −0.02 (72,896 scored cells, 139 samples); benign myofibroblasts 0.43 (5,741 cells, 20 samples); S01, S03 and S06 0.67 (200,285 cells, 139 samples); tumor states 0.67 (140,066 cells, 135 samples). AUC, S01, S03 and S06 versus benign myofibroblasts 0.73 and versus tumor states 0.50. Within the 13 samples with at least 20 scored cells of both benign myofibroblasts and S01, S03 and S06, the benign median is lower in 12 (two-sided Wilcoxon signed-rank test, *P* = 0.001).

Before any further restriction, the S11 state was heterogeneous. Its median clone correlation was nearly as high as that of S01, S03 and S06 in MPNST (0.73 versus 0.78; 2,337 S11 cells) and CS (0.61 versus 0.67), and higher in RMS, but clearly lower in OS (0.43 versus 0.73; 5,715 cells), LPS (0.30 versus 0.65), MFS (0.28 versus 0.63) and UPS (0.22 versus 0.58). A LUM_SFRP2-like transcriptional state is therefore not by itself evidence of a benign cell. To define this state as stringently as possible as nonmalignant fibroblasts, we restricted S11 in scRNA-seq to DSRCT, where it forms the desmoplastic stroma, and OS, where it is easily separated from the tumor clone (**Fig. 4c**), and reassigned its 5,526 cells in other histologies to the closest of the other myofibroblast-like states in the scVI latent space. We refer to the remaining 6,024 S11 cells as benign myofibroblasts and to S01, S03 and S06 (218,541 cells) as malignant myofibroblast-like states. Importantly, this label rests on copy number evidence from malignant histologies. TGCT and GCTB cells assigned to these states, and AFX cells in the spatial data, are classified by transcriptional state and are not presumed malignant. In the spatial data, which cannot be typed for copy number, S11 (75,201 cells) was left unchanged and evaluated histologically. Spatial S11 cells are therefore putative benign myofibroblasts, defined by expression and morphology rather than copy number.

**Fig. 4:**
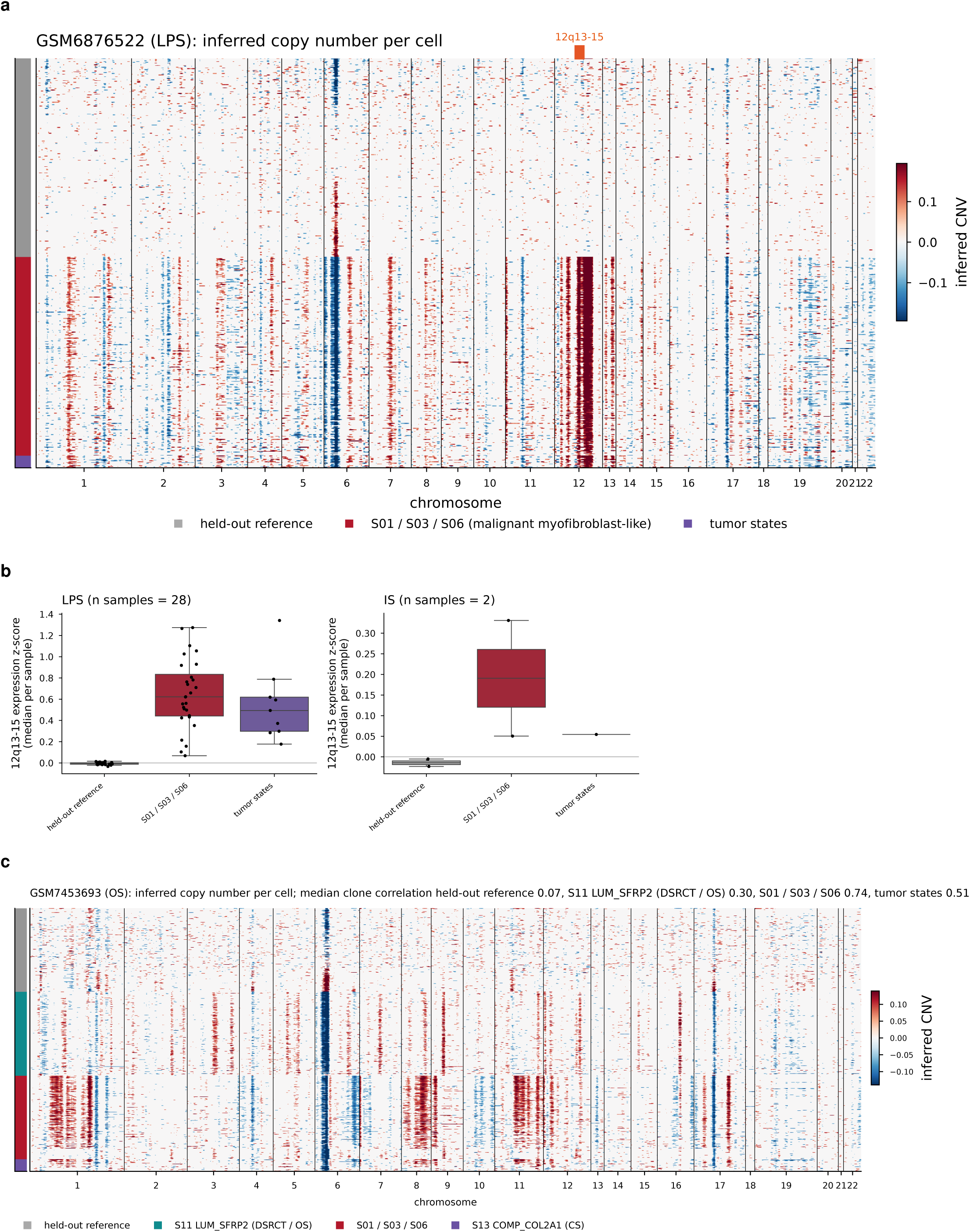
Detection of the 12q13-15 amplification in LPS and tumor clones in osteosarcoma. **a**, Inferred copy number per cell for an LPS sample without S11 cells (GSM6876522; 1,045 S01, S03 and S06 cells, 15 tumor-state cells and 570 held-out reference cells), up to 250 cells per group ordered by clone correlation. The malignant myofibroblast-like cells carry the 12q13-15 gain (orange bar; CDK4 57.7 Mb, HMGA2 65.8 Mb, MDM2 68.8 Mb, GRCh38) that is absent from the held-out reference. **b**, 12q13-15 expression z-score (mean of the region’s genes relative to the sample’s reference cells; median per sample, samples with at least 20 cells of the group) in LPS (28 samples) and IS (2 samples). **c**, Inferred copy number per cell for the OS sample GSM7453693 (held-out reference, S11, and S01, S03 and S06; inferCNV rerun for this sample with the main run’s reference split, which reproduces its calls). Median clone correlation: S11, 0.30; S01, S03 and S06, 0.74; reference, 0.07. S01, S03 and S06 carry gains of chromosomes 1, 8 and 11 and a loss of chromosome 10 that S11 lacks (mean inferred CNV, S01, S03 and S06 versus S11: chromosome 1, 0.015 versus −0.001; 8, 0.041 versus 0.006; 11, 0.027 versus 0.004; 10, −0.012 versus 0.002); S11 shares an apparent chromosome 6 loss (−0.030 versus −0.026). Across OS samples with at least 20 cells of both groups, the S11 median clone correlation is lower in 11 of 12.

Across all histologies, the malignant myofibroblast-like states had CNV scores and clone correlations similar to those of tumor state cells (median clone correlation 0.67 for both; area under the receiver operating characteristic curve (AUC) = 0.50), whereas benign myofibroblasts had a median clone correlation of 0.43 and held-out reference cells −0.02 (AUC for malignant myofibroblast-like versus benign cells, 0.73; **Fig. 3d**). Within the 13 samples with at least 20 scored cells of both groups, benign myofibroblasts had the lower median clone correlation in 12 (Wilcoxon *P* = 0.001).

### Clonal relationships of myofibroblast-like cells

Well-differentiated and dedifferentiated LPS are defined by, and IS characteristically harbors, amplification of 12q13-15 (CDK4, HMGA2 and MDM2)^33,34^, which provides a known clonal marker with which to gauge the sensitivity of CNV inference. In the LPS sample with the most malignant myofibroblast-like cells (GSM6876522), the malignant myofibroblast-like cells showed an inferred 12q13-15 gain, which was absent from held-out reference cells (**Fig. 4a**). Across LPS samples, myofibroblast-like cells demonstrated high 12q13-15 expression scores compared with reference cells (**Fig. 4b**). CNV inference therefore places malignant myofibroblast-like cells within the inferred tumor clone.

In the OS sample with the most cells in both groups (GSM7453693), the malignant myofibroblast-like cells carried gains of chromosomes 1, 8 and 11 and a loss of chromosome 10 that the 567 S11 cells lacked, and S11 had a median clone correlation of 0.30 against 0.74 for the malignant myofibroblast-like cells (Fig. 4c). Both groups showed an apparent loss of chromosome 6, which may reflect expression differences from the reference cells rather than a shared copy number change (**Fig. 4c**).

### Benign and malignant myofibroblast-like cells express distinct programs

To describe the programs that distinguish the two groups, we pooled scRNA-seq cells and compared benign myofibroblasts (6,024 cells) with the malignant myofibroblast-like states (218,541 cells) over the 1,277 highly variable genes detected in at least 5% of either group (**Fig. 5a**). After fold-change and detection thresholds, 119 genes were higher in benign myofibroblasts and 82 in the malignant myofibroblast-like states. Benign myofibroblasts expressed secreted Wnt modulators and matrix and growth factor genes (SFRP2, MMP3, COMP, IGF1, SPON1 and CXCL14), whereas the malignant states expressed HMGA2, NAV3 and ZFPM2-AS1 (shared by S03 and S06) and the osteoblastic gene IBSP (S01; **Fig. 5b**). In preranked gene set enrichment analysis (GSEA)^35,36^ of the hallmark gene sets^37^, benign myofibroblasts were enriched for EMT, coagulation, KRAS signaling and interferon-γ response, and the malignant states for mitotic spindle and G2M checkpoint, consistent with a proliferative program (**Fig. 5c**).

**Fig. 5:**
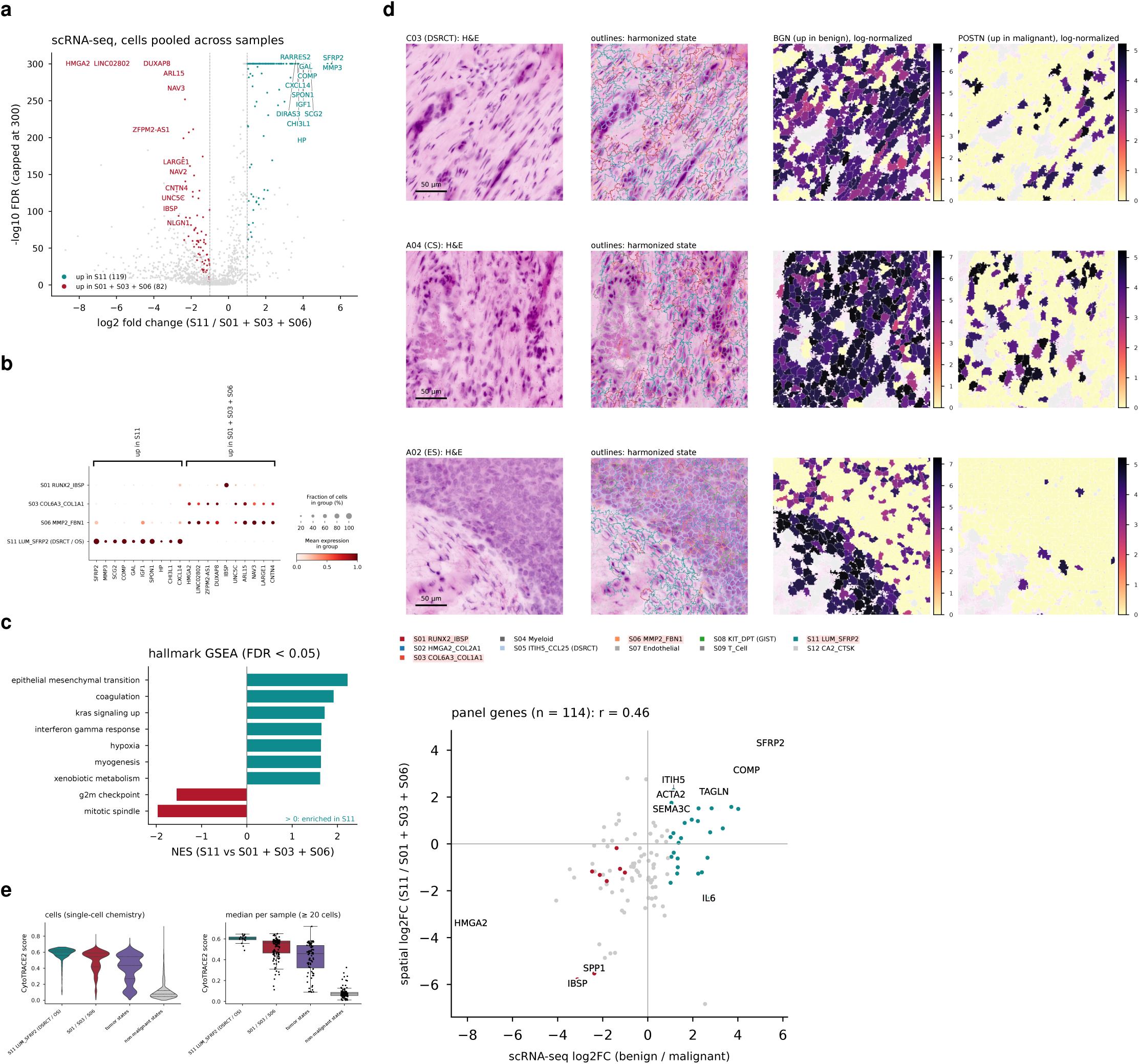
Expression programs of benign myofibroblasts and malignant myofibroblast-like cells. **a**, Differential expression in scRNA-seq with cells pooled across samples and histologies: benign myofibroblasts (S11 cells of DSRCT and OS; 6,024 cells) versus S01, S03 and S06 (218,541 cells); Wilcoxon rank-sum test on log-normalized expression of the highly variable genes detected in at least 5% of either group; Benjamini-Hochberg FDR (floored, for display, at 10^-300^). Called genes (FDR < 0.05, |log_2_fold change| ≥ 1, detected in at least 25% of the higher group): 119 up in S11 and 82 up in S01, S03 and S06. **b**, The ten called genes with the largest fold change in each direction across the four myofibroblast-like states (dot size, fraction of cells detecting the gene; color, mean expression scaled 0-1 per gene). **c**, Preranked GSEA of the Wilcoxon statistics against the 50 MSigDB hallmark gene sets (1,000 permutations; FDR < 0.05): seven sets enriched in S11 (largest NES: EMT 2.22, coagulation 1.91, KRAS signaling up 1.72, interferon-γ response 1.65, hypoxia 1.63) and two in S01, S03 and S06 (mitotic spindle −1.97, G2M checkpoint −1.55). **d**, Spatial correlate. Left, 250 µm x 250 µm windows containing both benign and malignant myofibroblast-like cells in C03 (DSRCT; 116 S11 and 103 S01, S03 and S06 cells), A04 (CS; 101 and 62) and A02 (ES; 63 and 62): H&E, proseg outlines colored by harmonized state, and cells filled by log-normalized expression of BGN (up in benign myofibroblasts) and POSTN (up in S01, S03 and S06). Scale bars, 50 µm. Bottom left, log_2_fold change S11/(S01 + S03 + S06) in the G4X data against scRNA-seq for the 114 tested panel genes (*r* = 0.46; 28 of the 38 called genes on the panel change in the same direction). **e**, CytoTRACE2 potency (0, differentiated; 1, totipotent) of S11, S01, S03 and S06, tumor states and nonmalignant states (single-cell chemistry; cells, left; per-sample medians for samples with ≥20 cells, right): S11 median 0.60; S01, S03 and S06 0.55 (AUC versus S11, 0.26); tumor states 0.43.

The program was reproduced in tissue. For the 114 tested genes on the G4X panel, fold changes between S11 and the malignant myofibroblast-like states in the spatial data correlated with those in scRNA-seq (*r* = 0.46; **Fig. 5d**). In windows containing both populations in DSRCT (C03), CS (A04) and ES (A02) sections, cell segmentation on H&E showed BGN-high S11 cells in fibrous strips beside POSTN-expressing malignant myofibroblast-like cells (**Fig. 5d**).

CytoTRACE2^38,39^ did not assign lower developmental potency to benign cells in single-cell data: benign myofibroblasts scored highest (median 0.60), above the malignant myofibroblast-like states (0.55; AUC 0.26) and tumor states (0.43; **Fig. 5e**).

### Putative benign and malignant myofibroblast-like cells occupy separate niches

Unsupervised niche detection with CellCharter^40^, which aggregates each cell’s resolVI representation over its spatial neighbors, partitioned the spatial data into nine niches that we named by their dominant states and histologies (**Fig. 6c** and **Extended Data Fig. 4**): a tumor core (N0; small round cell sarcomas and GIST), a GIST hypervascular tumor niche (N1), a myofibroblast-like tumor niche (N2; mainly S03, S06 and S01 in MPNST, OS, MFS and IS), a myeloid-rich niche of TGCT and AFX (N3), DSRCT nests with LUM_SFRP2 stroma (N4; 59% S05 and 18% S11 cells), a LMS tumor niche (N5), an inflamed myofibroblast-like tumor niche (N6; UPS and MFS), a perivascular niche (N7) and a RUNX2_IBSP osteoclast-rich niche of GCTB (N8). The malignant myofibroblast-like states thus formed tumor niches of their own (N2 and N6), whereas S11 fell mainly into the DSRCT niche N4 and the perivascular niche N7.

**Fig. 6:**
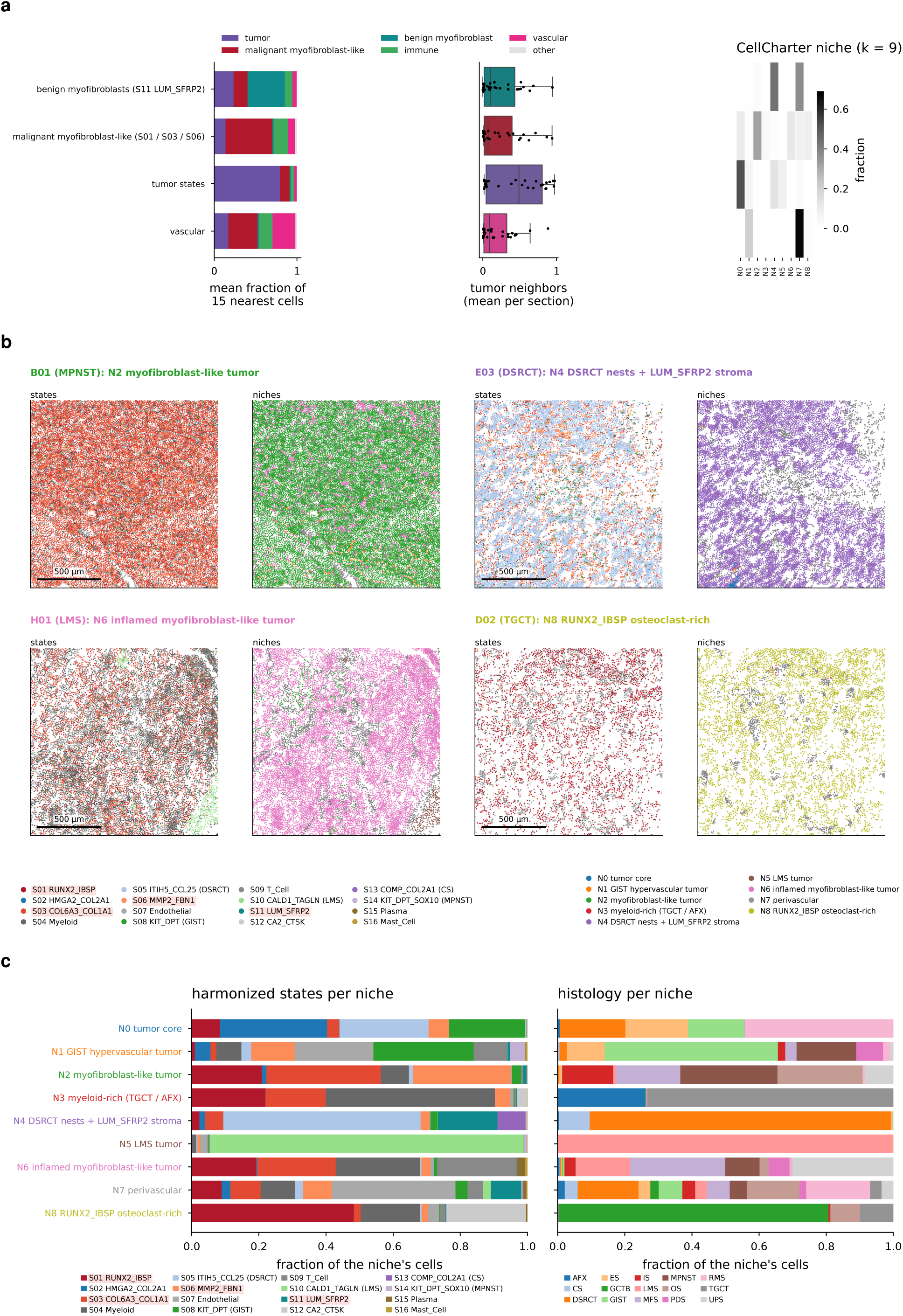
CellCharter niches: composition, histology and tissue context. Niches were identified with CellCharter on the resolVI latent space aggregated over three layers of each section’s Delaunay graph (Gaussian mixture, *k* = 9, chosen by cluster stability) and named after their dominant states and histologies: N0 tumor core (RMS 44%, DSRCT 19%, ES 19%); N1 GIST hypervascular tumor (GIST 52%, MPNST 18%, ES 11%); N2 myofibroblast-like tumor (MPNST 29%, OS 25%, MFS 19%); N3 myeloid-rich (TGCT 73%, AFX 26%); N4 DSRCT nests with LUM_SFRP2 stroma (DSRCT 90%, CS 9%); N5 LMS tumor (LMS 100%); N6 inflamed myofibroblast-like tumor (UPS 30%, MFS 28%, LMS 16%); N7 perivascular (RMS 19%, DSRCT 18%, OS 16%); N8 RUNX2_IBSP osteoclast-rich (GCTB 80%, TGCT 10%, OS 9%). **a**, Left, mean composition of the 15 nearest cells (same section; classes: tumor, malignant myofibroblast-like, benign myofibroblast (S11), immune, vascular and other) around putative benign myofibroblasts (all spatial S11 cells), malignant myofibroblast-like cells (S01, S03 and S06), tumor-state cells and vascular cells; tumor neighbors 24%, 14%, 80% and 17%, respectively. Center, tumor neighbors per section. Right, distribution of each class over niches N0–N8. **b**, Four sections, each zoomed (1.5 mm × 1.5 mm; ≥85% covered by tissue) on one stroma-related niche, colored by harmonized state (left of each pair) and by niche (right): B01 (MPNST), N2; E03 (DSRCT), N4; H01 (LMS), N6; D02 (TGCT), N8. Scale bars, 500 µm. **c**, Harmonized state composition (left) and histology contribution (right) of each niche.

Spatial S11 cells (putative benign myofibroblasts) and malignant myofibroblast-like cells also occupied different neighborhoods (**Fig. 6a**). Tumor state cells made up 24% of the 15 nearest neighbors of S11 cells, 14% of those of malignant myofibroblast-like cells and 80% of those of tumor state cells. S11 cells were surrounded mainly by other S11 cells (45% of neighbors; 17% malignant myofibroblast-like cells), whereas malignant myofibroblast-like cells were surrounded by cells of the same group (57%; 2% S11), so the two populations rarely intermix. Zoomed views of four histological sections highlight the niches (**Fig. 6b**).

### Histology of benign myofibroblasts and malignant myofibroblast-like regions

At full H&E resolution, S11-dominated windows in DSRCT (C03 and D03; 73% S11 cells each) consisted of bland, elongated spindle cells in collagenous stroma, next to nests of densely packed small round tumor cells of the S05 state in the same section (**Fig. 7a,b**). S11 was also found in fibrous tissue outside of the tumor in sarcomas other than DSRCT (CS A04, ES A02 and IS B03). The window in CS (82 of 149 cells S11) lay in the outer fibrous layer beside the tumor lobules and contrasted with the large, pleomorphic chondrosarcoma cells of the same section (**Fig. 7c**). In contrast, windows dominated by the malignant myofibroblast-like states S03 and S06 in MPNST, MFS and UPS (64-76% of cells) were densely cellular, with enlarged, hyperchromatic and pleomorphic nuclei (**Fig. 7d–g**), and an atlas of up to six windows per malignant myofibroblast-like and tumor state from different sections provides reference images across sections and histologies (**Extended Data Fig. 5**).

**Fig. 7:**
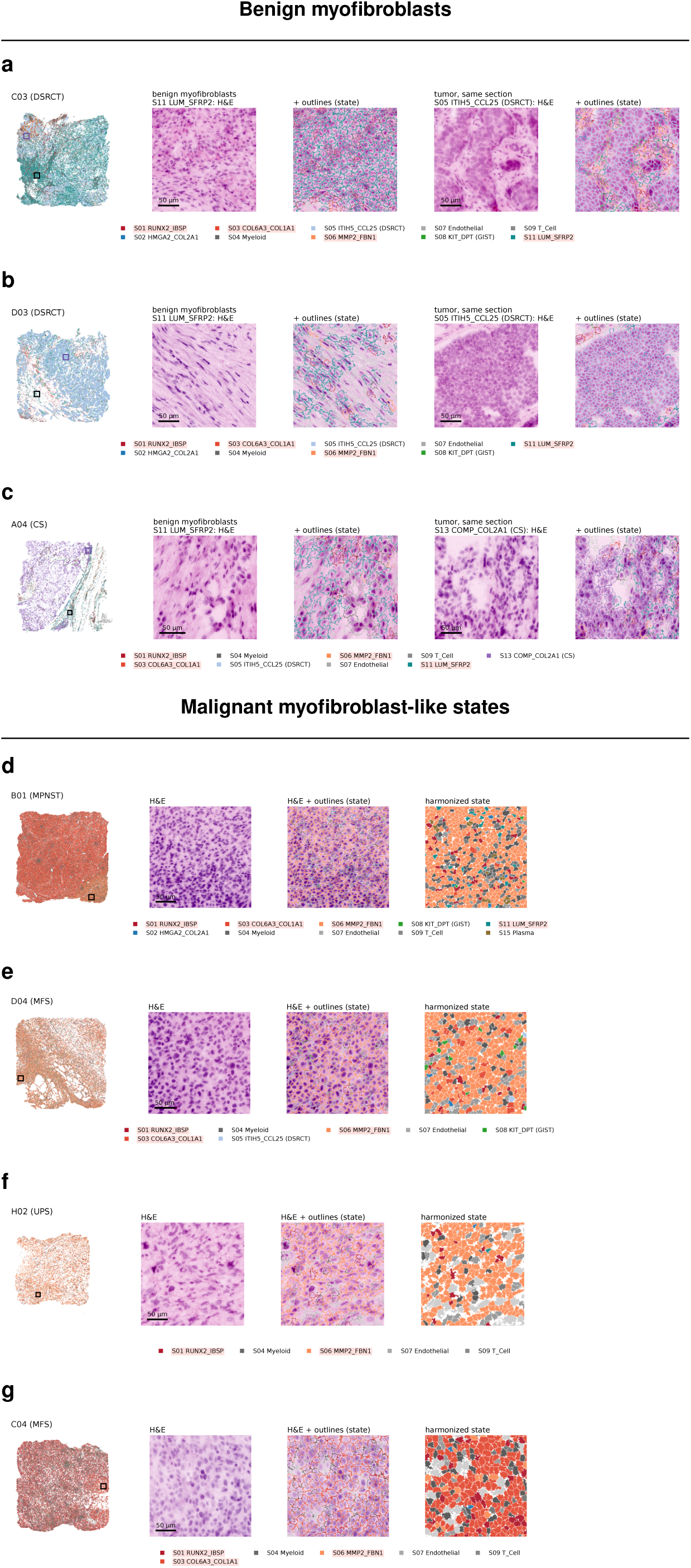
Benign myofibroblasts beside the same section’s tumor cells, and malignant myofibroblast-like regions (H&E). **a**-**c**, Each row shows a section overview (cells colored by harmonized state; black box, S11 window; purple box, tumor window), the S11 window as full-resolution H&E (0.3125 µm per pixel) and with proseg cell outlines colored by harmonized state, and a window of the same section’s most frequent tumor state shown the same way. **a**, C03 (DSRCT): S11 window 250 µm x 250 µm, 352 of 480 cells S11; tumor window 335 of 520 cells S05. **b**, D03 (DSRCT): S11 window 87 of 120 cells; tumor window 736 of 809 cells S05. **c**, A04 (CS), S11 in fibrous tissue outside the tumor: 200 µm x 200 µm window, 82 of 149 cells S11; tumor window 250 µm x 250 µm, 243 of 332 cells S13. **d**–**g**, Section overview, H&E, H&E with proseg outlines colored by harmonized state and cells filled by harmonized state for 250 µm x 250 µm windows of the malignant myofibroblast-like states S03 and S06 in histologies with scRNA-seq CNV evidence. **d**, B01 (MPNST), 468 of 718 cells in the target states. **e**, D04 (MFS), 313 of 458. **f**, H02 (UPS), 208 of 272. **g**, C04 (MFS), S03, 185 of 289. Scale bars, 50 µm.

### Predicted functional dependencies of the harmonized states

Finally, we predicted gene dependencies of the harmonized states from expression (**Fig. 8**). Elastic net models^41^ trained on single-cell transcriptomes of 167 cancer cell lines, aggregated into 25-cell metacells as previously described^42^, predict the DepMap CRISPR gene effect (Chronos^43,44^: more negative values indicate stronger dependency). We applied the 317 models that performed well in cell lines to scRNA-seq metacells built in the same way within each sample and harmonized state.

**Fig. 8:**
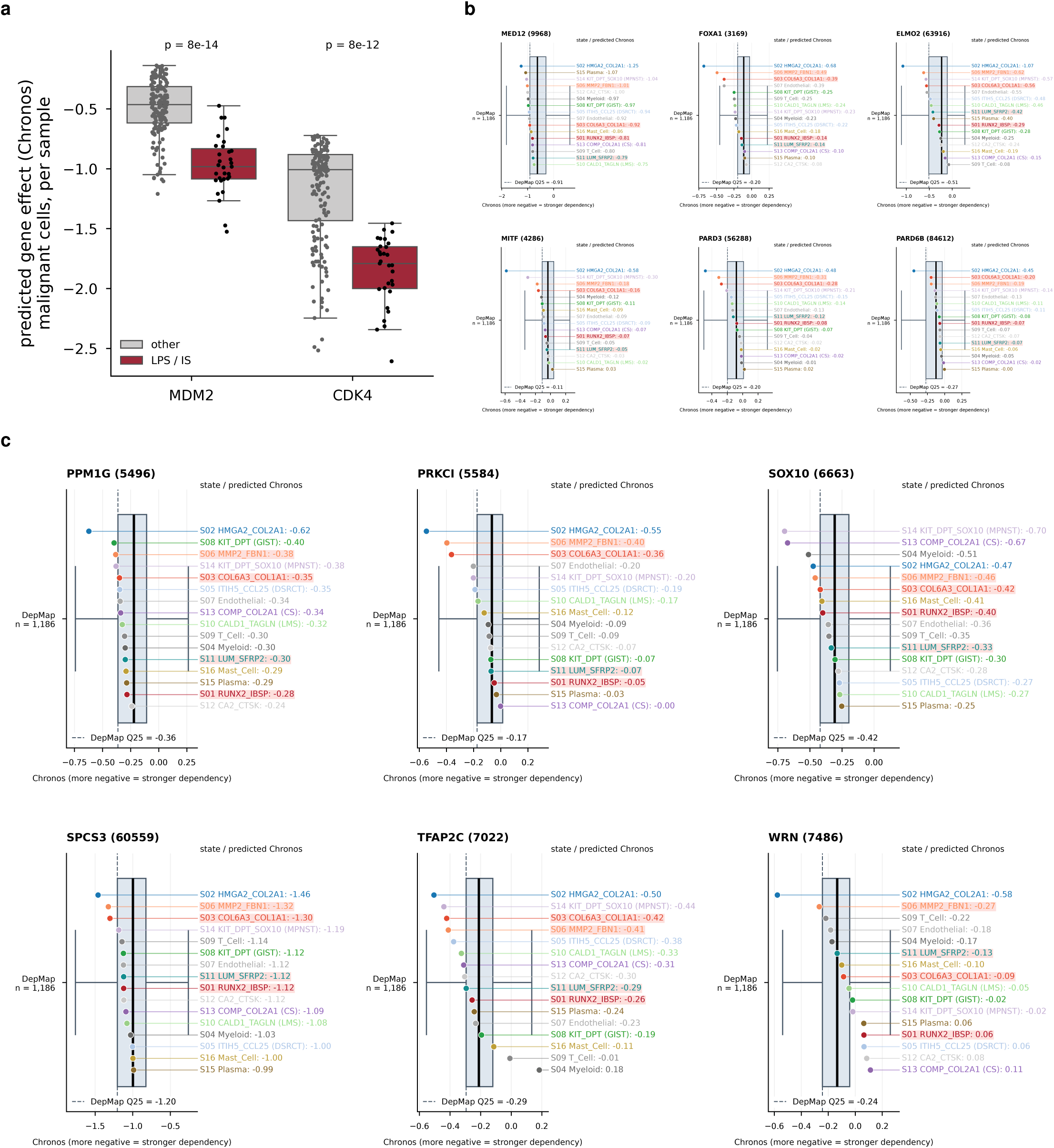
Predicted functional dependencies of the harmonized states. Elastic net models predicting the DepMap Chronos gene effect (more negative values indicate stronger dependency) from expression were trained on single-cell RNA-seq of 167 cancer cell lines aggregated into 25-cell metacells; the 317 models with out-of-fold Pearson *r* > 0.2 and FDR < 0.001 were refitted on all lines^42^ and applied to scRNA-seq metacells built in the same way within each sample and harmonized state (at most 20 metacells per group). **a**, Positive control: predicted MDM2 and CDK4 gene effect in the malignant cells (tumor states and S01, S03 and S06; per-sample means) of LPS and IS, which carry the 12q13-15 amplification, versus other histologies (MDM2 median −0.98 versus −0.46; CDK4 −1.79 versus −1.01; 31 versus 165 samples; one-sided Mann-Whitney *U* test, *P* = 8 x 10^-14^ and 8 x 10^-12^). **b**,**c**, Predicted gene effect of each harmonized state in DepMap format for MED12, FOXA1, ELMO2, MITF, PARD3 and PARD6B (**b**) and PPM1G, PRKCI, SOX10, SPCS3, TFAP2C and WRN (**c**). Box, measured Chronos gene effect across 1,186 DepMap cell lines (median, interquartile range; whiskers, 1.5 x interquartile range; dashed line, lower quartile). Lollipops, mean predicted gene effect of each state’s metacells, ordered from strongest dependency (myofibroblast-like states shaded). SOX10 is a control for MPNST: its strongest predicted dependency is in S14 (−0.70). The same display for all 317 genes is provided as **Supplementary Data 1**.

As a positive control, the malignant cells (tumor states and malignant myofibroblast-like states) of LPS and IS, which carry the 12q13-15 amplification, demonstrated stronger predicted dependency on MDM2 and CDK4 (**Fig. 8a**).

We displayed the predictions against the measured gene effects of 1,186 DepMap cell lines (**Fig. 8b,c**; all 317 genes in **Supplementary Data 1**). SOX10 served as a lineage control: its strongest predicted dependency was in the MPNST state S14 KIT_DPT_SOX10. Among the genes displayed, the RMS and ES state S02 HMGA2_COL2A1 had the strongest predicted dependency on MED12, FOXA1, ELMO2, MITF, PARD3, PARD6B, PPM1G, PRKCI, SPCS3, TFAP2C and WRN. Most of these predicted dependencies were also stronger in one or more of the malignant myofibroblast-like states than in the benign myofibroblast state.

## Discussion

By integrating single-cell and spatial transcriptomes across 16 histologies of sarcoma and related mesenchymal neoplasms through a consensus harmonization, we identified a set of cell states shared by both modalities, among them four myofibroblast-like states that recur across histologies. Morphology, CNV inference and a known clonal amplification together separated these states into a benign myofibroblast state, LUM_SFRP2, and three malignant myofibroblast-like states, RUNX2_IBSP, COL6A3_COL1A1 and MMP2_FBN1. The malignant states shared the tumor’s clonal copy number profile, including the 12q13-15 amplicon of LPS, expressed a proliferative program distinct from the matrix and Wnt-modulating program of benign myofibroblasts and, in tissue, formed cellular neighborhoods distinct from those of fibrotic nonmalignant stromal cells. Expression-based dependency models recovered the expected MDM2, CDK4 and SOX10 dependencies and nominated candidate dependencies of the malignant myofibroblast-like states.

Our findings extend to sarcoma the observation that malignant cells across cancers recur in a limited number of transcriptional states. Programs shared across thousands of carcinomas, gliomas and melanomas and across cancer cell lines include mesenchymal and partial EMT programs^13–15,45^. In glioblastoma, for example, malignant cells transition between a small number of states whose frequencies are shaped by the tumor’s genetic alterations^46^. The malignant myofibroblast-like states represent an analogous recurring state in mesenchymal tumors, one on which sarcoma cells of different lineages and driver alterations appear to converge. Likewise, fibroblasts across tissues and carcinomas converge on a few activated, myofibroblast-like programs, and the matrix program shared by all four myofibroblast-like states closely resembles these programs^18–20^.

Our data are also consistent with studies of individual sarcomas that describe malignant cells with mesenchymal or progenitor-like programs. In dedifferentiated LPS, Gruel et al. identified tumor adipocyte stem cells that resemble the adipose stromal progenitors of normal fat and carry the ancestral alterations shared by the well differentiated and dedifferentiated components^11^. The 12q13-15 amplicon in the malignant myofibroblast-like cells of LPS agrees with such a stromal progenitor-like malignant compartment. In Ewing sarcoma, a translocation-driven tumor, cells with low EWSR1-FLI1 activity shift from cell-cell to cell-matrix adhesion and become migratory and invasive, showing that even sarcomas defined by a single fusion oncogene can adopt mesenchymal programs^7,47^. Progenitor-like malignant states have similarly been described in RMS^9,10^. Alternatively, UPS appears to arise through distinct evolutionary pathways from complex genomes^5^, consistent with our finding that the tumor consensus of UPS and MFS was formed largely by myofibroblast-like cells. Finally, the segregation of malignant myofibroblast-like cells into distinct tumor niches parallels the tumor-specific keratinocytes of cutaneous squamous cell carcinoma, which occupy a distinct fibrovascular niche^48^.

Our findings most directly challenge how fibroblast-like cells are annotated in single-cell studies of sarcoma. Following the carcinoma paradigm, in which fibroblasts lack the copy number alterations of malignant cells^13,16,22^, sarcoma atlases have generally treated fibroblasts and mesenchymal stromal cells as part of the microenvironment. In advanced osteosarcoma, Zhou et al. described fibroblasts and mesenchymal stem cells alongside malignant osteoblastic cells as components of the tumor microenvironment^8^, and a single-cell landscape of UPS likewise separated tumor cells from fibroblasts and mesenchymal stem cells^49^. Our atlas includes the osteosarcoma cohort of Zhou et al., and in both OS and UPS the myofibroblast-like cells largely shared the tumor’s inferred copy number profile and formed most of the tumor consensus. Fibroblast populations defined by marker genes in these histologies are therefore likely to contain a substantial fraction of malignant cells.

The shared myofibroblast-like phenotype also offers a new perspective on sarcoma plasticity. In MPNST, a mesenchymal neural crest-like malignant subpopulation was proposed as a stem-like state associated with clinical severity^50^, and UPS has been proposed to arise from mesenchymal stem cells^49^. The recurrence of the same malignant myofibroblast-like states across histologies with different lineages and drivers suggests instead that such mesenchymal programs can represent a convergent state that sarcoma cells of many lineages enter. Consistent with this, CytoTRACE2^38,39^ assigned the highest developmental potency not to malignant myofibroblast-like cells but to benign myofibroblasts. Potency estimates alone are therefore not sufficient to designate mesenchymal-like sarcoma cells as stem-like. More broadly, sarcoma classification rests on the lineage of differentiation and on pathognomonic genetic alterations, yet at the level of transcriptional cell states, sarcomas appear less distinct than this classification implies.

Our study has several limitations. First, the distinction between benign and malignant myofibroblast-like cells rests on harmonized states, so cellular heterogeneity within states is not captured. Second, benign myofibroblasts in scRNA-seq were limited to two histologies that could offer relative certainty of a nonmalignant component. Thus, part of the contrast with the malignant states may reflect histology, and the pooled differential expression ignores sample structure. Third, S01 RUNX2_IBSP contains the malignant cells of OS and the neoplastic, but not malignant, stromal cells of GCTB, and its grouping with the other myofibroblast-like states reflects its shared matrix program and broad distribution rather than a common lineage. Fourth, expression-based CNV inference can be confounded by coordinated expression of neighboring genes^23^. The empirical held-out null, the use of each sample’s own tumor profile and the concordance with the 12q13-15 amplicon mitigate, but do not eliminate, this concern. Further, in histologies without a distinct tumor state, the tumor consensus was formed largely by the malignant myofibroblast-like cells themselves, so their clone correlation there is not independent evidence of malignancy. In these histologies the 12q13-15 amplicon in LPS and the within-sample comparison with S11 in OS provide the independent support. Fifth, the harmonization depends on choices made by judgment, including the co-association cut and the rules defining S11 and placing unmatched clusters. Sixth, dependency predictions extrapolate from cancer cell lines and are not measured dependencies. Seventh, the cohort includes benign or locally aggressive (TGCT and GCTB) and generally indolent (AFX) neoplasms, containing cells in myofibroblast-like states that are named by transcriptional similarity rather than by evidence of malignancy. Finally, the spatial cohort comprises 1-4 sections per histology.

In summary, the myofibroblast-like phenotype emerges as a convergent cellular state across sarcoma histologies, shared by nonmalignant fibroblasts and malignant cells harboring tumor-specific clonal alterations. Distinguishing these populations has important implications for the annotation of sarcoma ecosystems, the interpretation of stromal transcriptional signatures and the development of therapies targeting the myofibroblast-like compartment. Fundamentally, these findings expand our understanding of sarcoma cell plasticity, revealing a capacity for malignant cells across distinct histologies to adopt phenotypic identities traditionally ascribed to nonmalignant myofibroblast differentiation.

## Methods

### Ethics and samples

This study was performed under an institutional review board-approved protocol 80307 at Stanford University. FFPE tissue blocks were identified and retrieved from the Stanford University Department of Pathology archive. Blocks were selected based on corresponding hematoxylin and eosin (H&E) stains previously performed by the Department of Pathology, with guidance and annotation by a pathologist (M.M.L.).

The scRNA-seq data were systematically compiled by searching for all publicly available scRNA-seq datasets of all human sarcomas as previously described^20^, in NCBI’s Gene Expression Omnibus (GEO) repository and the Broad Institute’s Single Cell Portal. Sarcoma datasets published from January 2014 through November 2025, that included ‘Expression profiling by high throughput sequencing’ from ‘Homo sapiens’ were included in the search. The initial search was broad in order to comprehensively capture all published datasets, and included MeSH Terms ‘sarcoma’, ‘Gastrointestinal Stromal Tumors’, ‘hemangioendothelioma’, ‘giant cell tumors’, ‘chondroma’, ‘MPNST’ (all fields) and broader searches of some of these terms independent of MeSH Terms.

Additionally, separate searches were performed for rarer sarcomas drawn from the WHO classification^51^ and included the following tumors: Solitary fibrous tumor, inflammatory myofibroblastic tumor, low-grade myofibroblastic sarcoma, superficial CD34-positive fibroblastic tumor, myxoinflammatory fibroblastic sarcoma, malignant solitary fibrous tumor, plexiform fibrohistiocytic tumor, angiosarcoma, glomus tumor, malignant glomus tumor, EBV-associated smooth muscle tumor, ectomesenchymoma, melanotic malignant nerve sheath tumor, malignant granular cell tumor, malignant perineurioma, ossifying fibromyxoid tumor, malignant phosphaturic mesenchymal tumor, NTRK-rearranged spindle cell neoplasm, epithelioid sarcoma, rhabdoid tumor, malignant perivascular epithelioid tumor, intimal sarcoma, malignant ossifying fibromyxoid tumor, undifferentiated sarcoma, undifferentiated spindle cell sarcoma, undifferentiated pleomorphic sarcoma, undifferentiated round cell sarcoma, round cell sarcoma with EWSR1-non-ETS fusions, CIC-rearranged sarcoma, sarcoma with BCOR genetic alterations.

Each GSE was manually screened to exclude any duplicate datasets, samples that were not sarcomas, any data that was not single cell or single nuclear RNA sequencing, genetically modified or *ex vivo* experimentally treated tumors, non-human tumor samples, or data derived from in vitro or in vivo models (such as cell lines, organoids, and PDXs). Data were all screened to include only malignant sarcomas and two mesenchymal neoplasms of benign or intermediate (locally aggressive) behavior, GCTB and TGCT. Data were also screened to exclude samples that were not generated using droplet-based sequencing platforms and data for which unprocessed alignment outputs or mappable FASTQs were unavailable. Samples that underwent sorting, other than live/dead sorting, prior to sequencing were also excluded. For samples that had raw, unfiltered Cell Ranger output files, DropletUtils^52^ was used to generate filtered datasets. For samples that did not have raw alignment files but had FASTQs available, raw reads were downloaded from SRA and processed with Cell Ranger v9.0.0 (cellranger count, default settings) against the 10x Genomics GRCh38-2024-A reference (four series, **Supplementary Table 1**). Each GSM was then individually annotated with metadata compiled from both the GEO accessions and their associated published manuscripts, when available. All screening and annotation for each dataset was performed by two independent authors on this study, in order to minimize annotation errors.

### scRNA-seq data compilation and quality control

The scRNA-seq atlas (scBase) comprised 202 publicly available human tumor samples from 14 histologies, drawn from 33 GEO series (**Supplementary Table 1**). The 33 series are associated with 32 publications^8–12,30,50,53–77^. Profiles were generated with 10x Genomics (32 series) or GEXSCOPE (1 series) chemistries, as single-cell (25 series), single-nucleus (6 series) or both (2 series). Per-series sample and cell numbers after quality control are given in **Supplementary Table 1**. For each sample, raw counts were placed in a common feature space of the 38,584 unique gene names of the GRCh38-2024-A reference (genes matched by name, keeping the first copy of a duplicated name; genes absent from a sample set to zero and genes outside this list dropped), and quality-control metrics were computed with Scanpy^78^. Before this step, each per-sample matrix was verified to be identical to its source file (all cells, genes and counts). Cells were retained with at least 5,000 UMIs, at least 500 detected genes and less than 10% mitochondrial reads, applied per sample before concatenation; two files lacked mitochondrial genes, so the mitochondrial filter had no effect for them. This retained 609,703 of 1,961,996 cells. Histology labels were standardized across source studies.

### G4X spatial transcriptomics and segmentation

Spatial profiling was performed on 32 FFPE tissue sections on one G4X flow cell; two sections (B02, ES; B04, CS) failed run quality control (median 7 and 3 transcripts per cell, compared with 36 to 277 for the other sections) and were excluded, leaving 30 sections. Profiling was carried out as previously described^79^. Briefly, FFPE blocks were evaluated using corresponding H&E-stained sections to select tissue for spatial profiling. Blocks were sectioned at 5 μm onto gel pads, and selected tissue regions were transferred to functionalized glass slides according to Singular’s protocol. Regions selected for profiling were annotated by a pathologist in this study (M.M.L.). Slides underwent deparaffinization, rehydration, and antigen retrieval, followed by hybridization with a Singular G4X custom 347-gene sarcoma panel. The custom panel was designed using a combination of markers previously described across sarcomas, along with markers highly and uniquely expressed in the scBase atlas. Probe ligation and in situ rolling circle amplification were subsequently performed. Slides were conditioned, framed, and loaded onto the G4X In Situ Multiomics instrument. Fluorescent H&E imaging and spatial RNA profiling were performed on the G4X platform. After removal of negative control probe reads (NCP, NCS), cells were segmented in 2D with proseg^25^ (v3.0.4, initialized from the instrument’s Cellpose nuclear segmentation). For each section, the proseg SpatialData table was read, negative control and nontranscript probes (NCP, NCS and GDNA) were removed, and raw transcript counts and cell centroids (in µm) were combined across sections. Cells were first required to have at least 20 transcripts and at least 5 genes (2,569,355 to 2,453,857 cells) and then a cell area between the 0.5th and 95th percentiles of the remaining cells (64–382 µm^2^; cells tied at the bounds were kept) to remove debris and merged cells, yielding 2,324,891 cells.

### Integration, embedding and clustering

For scRNA-seq, genes detected in at least 20 cells were retained and 3,000 highly variable genes were selected on raw counts across all cells (no batch key) with the seurat_v3 method^80^. scVI^26,27^ (scvi-tools 1.4.2) was trained with 30 latent dimensions, 2 layers, a negative binomial likelihood and sample as the batch variable for 25 epochs (seed 0). For the spatial data, resolVI^28^ (scvi.external.RESOLVI) was trained on raw counts with section as the batch variable and the default architecture (10 latent dimensions, 2 layers, 32 hidden units, 128 encoder units, dropout 0.05, negative binomial likelihood and 50 neighbor mixture components), unsupervised, for 25 epochs with seed 0. For each modality, a 15 nearest neighbor graph was built on the latent space, embedded with UMAP^81^ (minimum distance 1 for scRNA-seq) and clustered with the Leiden algorithm^29^ (igraph implementation; scRNA-seq resolution 2, seed 0, 110 clusters; spatial resolution 5, 2 iterations, seed 0, 94 clusters). Each cluster received an initial manual cell type annotation (scRNA-seq, at the level of the 110 Leiden clusters; spatial, at the level of the 91 clusters of an earlier resolution-5 Leiden clustering of the same resolVI latent space, each cluster’s label assigned to its cells), which was used to define reference cells for CNV inference and to name harmonized states. UMAP embeddings were plotted with custom matplotlib code (randomized point order, rasterized points).

### Cross-modal consensus harmonization

Leiden clusters with fewer than 30 cells were merged into their most similar cluster of the same modality (correlation of mean profiles). Expression was restricted to the 347 panel genes, normalized to counts per 10^4^ on these genes, log-transformed (log1p) and z-scored per gene within each modality. A multinomial logistic regression (scikit-learn^82^; L2 penalty, inverse regularization strength C = 0.5, 400 iterations) was trained on up to 400 randomly sampled cells per cluster of one modality and applied to the sampled cells of the other modality, in both directions. For clusters *a* and *b* of different modalities, *P*(*a*→*b*) was the fraction of the sampled cells of *a* whose predicted label was *b*, and the similarity was *S* = √(*P*(*a*→*b*) · *P*(*b*→*a*)). Cluster pairs with *S* ≥ 0.05 formed a weighted graph with edges only between modalities, which was partitioned with the Leiden algorithm (leidenalg, RBConfiguration model, resolution 1.0). Communities containing clusters of both modalities became shared states, and clusters in single modality communities were grouped by initial manual annotations. A classifier trained on the resulting states (40,000 cells per modality, balanced across states) was applied across modalities, and pairs of states with a mean mutual confusion of at least 25% were merged iteratively.

The harmonization was run with seeds 1 through 10, single threaded so that each seed was exactly reproducible (verified with a replicate run of seed 1). The co-association of two clusters was the fraction of runs in which they shared a state. Clusters were grouped by average-linkage hierarchical clustering of 1 − co-association (SciPy^83^), cut at a distance of 0.7, so that groups were joined when their clusters shared a state in more than 30% of runs on average. Two manual joins of scRNA-seq clusters were retained: a cluster of about 24,000 cells that remained on its own and whose markers (AUTS2, HMGA2) matched the HMGA2_COL2A1 state was joined to that state, and a small cluster with plasma cell markers (CD79A, SDC1 and CD38) was joined to the plasma cell state. The clusters of the group containing the main DSRCT LUM_SFRP2 spatial cluster formed the S11 LUM_SFRP2 state only if at least 80% of their cells carried the LUM_SFRP2 annotation. The other clusters of that group joined the shared group with which they had the highest mean co-association. Single-modality groups were dissolved: each of their clusters joined the shared group to which at least 25% of its cells were assigned by the cross-modal classifier of the preceding consensus (cut 0.5; trained on the other modality), after mapping that consensus’s states to the new groups by majority overlap. Clusters without such a match, and single-modality erythrocyte and epithelial clusters (5,507 scRNA-seq cells), were excluded.

The resulting cluster-to-state assignment was frozen, and the harmonization was rerun with this assignment (seed 25, single-threaded) to compute consensus markers, names and cross-modal support. A state was considered shared when the less represented modality supplied at least 10% of its cells after normalizing for the number of cells per modality, and at least 30 cells. A state was named after the annotation that made up at least 50% of its cells, or otherwise after its top two consensus markers. States were assigned to groups (myofibroblast-like, tumor or nonmalignant) from a previous curated consensus according to cell overlap. Tumor states were designated histology-specific when at least 50% of their cells came from a single histology.

States whose clusters had a mean co-association with the other clusters of their state below 0.3 were flagged as low-stability, yielding no low-stability clusters. Agreement between partitions was measured with the ARI^84^. In scRNA-seq, to ensure S11 LUM_SFRP2 was restricted to nonmalignant cells, this state was restricted to DSRCT and OS on the basis of the inferred copy number analysis described below. Each S11 cell from another histology (5,526 cells) was reassigned to the state held by the majority of its 15 nearest S01, S03 and S06 cells in the scVI latent space (scikit-learn NearestNeighbors). Spatial S11 assignments were unchanged. Fig. 1b–d, Fig. 2 and Extended Data Fig. 2 show the states after this reassignment.

### Cross-modal correspondence

The spatial UMAP was mapped onto the scRNA-seq UMAP by the similarity transform (rotation, uniform scale and translation, with or without reflection) that best superimposed the median positions of the 16 states (orthogonal Procrustes analysis^32^). The variant with the smaller residual was used. For the quantitative test, each state’s mean expression over the 347 panel genes (counts per 10^4^ on the panel genes, log1p, *z*-scored within modality) was correlated between modalities (Pearson *r*), and a state was considered matched when its own counterpart was the best correlated state in the other modality.

### Copy number inference

CNVs were inferred for each scRNA-seq sample separately with infercnvpy^85^ (version 0.6.1; running bins of 100 genes evaluated every 10 steps; gene positions from GENCODE v44^86^) on log-normalized expression (counts per 10,000, log1p), following the approach of inferCNV^21,22^. The same 16,613 genes (autosomal, with a known position and detected in at least 1% of all cells) were used for every sample. In each sample, the immune (myeloid, T, plasma and mast cell) and endothelial cells, by initial annotation, were randomly split into two halves. Samples with fewer than 50 such cells were not analyzed (inferCNV was run in 161 of 202 samples). One half served as the copy number reference and the other was held out as a sample-specific empirical null. The CNV score of a cell was the mean absolute inferred CNV across windows. The tumor consensus profile was the mean CNV profile of all nonreference cells with CNV scores above the 99th percentile of held-out cells, and the clone correlation of a cell was the Pearson correlation across windows of its CNV profile with this consensus. Clone correlations were analyzed only in samples whose consensus contained at least 50 cells (139 of 202 samples). Cells were grouped by harmonized state, and inferCNV was used as supporting evidence rather than to classify individual cells. Groups were compared with the AUC (the normalized Mann-Whitney *U* statistic). Within samples, comparisons with at least 20 scored cells of both groups were performed with a two-sided Wilcoxon signed-rank test on per-sample medians (SciPy^83^).

### Clonal analysis

The 12q13-15 score of a cell was the mean *z*-score of the expression of the 141 genes between 55 and 70 Mb on chromosome 12 (including CDK4, HMGA2 and MDM2) relative to the sample’s baseline reference cells (standard deviation floored at 0.1). Inferred CNV profiles were displayed for up to 250 cells per group, ordered by clone correlation. For the representative OS sample, inferCNV was rerun with the same settings to retain the cell-by-window matrix.

### Differential expression and gene set enrichment

scRNA-seq cells of the myofibroblast-like states were pooled across samples and histologies. Benign myofibroblasts (S11 cells of DSRCT and OS) were compared with S01, S03 and S06 cells using the Wilcoxon rank-sum test in Scanpy^78^ (rank_genes_groups) on log-normalized expression of the 3,000 highly variable genes used for scVI, restricted to the 1,277 genes detected in at least 5% of either group, with Benjamini-Hochberg correction^87^. Genes were called with FDR < 0.05, an absolute log_2_fold change of at least 1 and detection in at least 25% of cells of the higher group. Preranked GSEA^35^ (GSEApy^36^ prerank, 1,000 permutations) of the Wilcoxon statistics was performed against the 50 MSigDB hallmark gene sets^37^. For the spatial correlate, log_2_fold changes between all spatial S11 cells and S01, S03 and S06 cells were computed for the 114 tested panel genes and correlated with the scRNA-seq fold changes (Pearson *r*). Tissue windows (250 µm x 250 µm) containing both groups were selected in the three histologies with the most cells of the scarcer group in such a window (TGCT and GCTB excluded), and cells were colored by the log-normalized expression of BGN and POSTN, the called panel genes most highly expressed in each group’s cells.

### Developmental potency

CytoTRACE2^39^ (cytotrace2-py 1.1, human model) was applied to the raw counts of every scRNA-seq cell, with each sample processed as a separate batch. Scores range from 0 (differentiated) to 1 (totipotent). Groups were compared with the AUC, separately for single-cell and single-nucleus chemistries, at the level of cells and of per-sample medians for samples with at least 20 cells per group.

### Spatial niches and neighborhoods

Spatial niches were identified with CellCharter^40^ (version 0.3.7) and Squidpy^88^. For each section, a Delaunay graph of cell centroids was built (edges longer than the 99th percentile removed), and each cell’s resolVI latent vector was aggregated with those of its neighbors up to three graph layers away. Gaussian mixture models were fitted on a training set of 150,000 cells balanced across sections (5,000 per section; neighbor aggregation by mean) for k = 4–20 (ClusterAutoK, up to 10 repeats per k), and k = 9, a local maximum of cluster stability, was chosen. Refitting the mixture models gave partly different niches (adjusted Rand index 0.58 with the saved niches after matching labels by the Hungarian algorithm^89^ on shared cells), so the saved niche assignment was used for all analyses. Niches were named after their dominant states and histologies. For each spatial cell, the 15 nearest cells in the same section (by centroid) were classified as tumor, malignant myofibroblast-like (S01, S03 and S06), benign myofibroblast (S11), immune, vascular or other. Neighborhood compositions were averaged per group and per section.

### Morphology on H&E

H&E images were analyzed at full resolution (0.3125 µm per pixel) with proseg cell outlines overlaid. For representative views of each state (Fig. 2d and Extended Data Fig. 3b), the 150 µm x 150 µm window with the most cells of that state was identified in each section, requiring at least 40 cells of which at least 60% were in the state. When no window had at least 60 state cells, a 45% share at 150 µm or a 35% share in a 200 µm window was used if it yielded more state cells (S14 in Fig. 2d: 200 µm, 52 of 146 cells). Tumor states were searched in the histologies contributing at least 10% of their spatial cells and myofibroblast-like states in histologies with scRNA-seq-based inferred CNV evidence. The S11 window of Fig. 2d is a 150 µm crop of the D03 window of Fig. 7b. Fig. 7 used 250 µm x 250 µm windows with at least 80 cells and at least 50% target cells (relaxed to 35% and then 20% if no section qualified), with S11 windows in DSRCT and malignant myofibroblast-like windows in histologies with CNV evidence; the S11 window outside the tumor (Fig. 7c) was the 200 µm window with the most S11 cells in a sarcoma other than DSRCT that had at least 40% S11 cells, at most 15% tumor cells and at most 30% tumor cells within 600 µm. Fig. 5d windows were the 250 µm windows with the most cells of the scarcer of S11 and the malignant myofibroblast-like states (at least 20 of each), one per histology. The atlas (Extended Data Fig. 5) applied the 150 µm rule (otherwise a 100 µm window with at least 15 cells) to up to six sections per state, different histologies first.

### Predicted gene dependencies

Gene dependencies were predicted with elastic net regression models^41^ that map expression to the DepMap CRISPR gene effect (DepMap Release 25Q3) (Chronos^43,44^: more negative values indicate stronger dependency). The models were trained on single-cell RNA-seq of 167 cancer cell lines, aggregated into metacells (25 randomly drawn cells of one line, at most 20 metacells per line; counts summed, normalized to 10,000 counts and log1p-transformed; metacells weighted so that each line contributed equally), with 3,000 standardized expression features per model. Hyperparameters (L1 ratio 0.1, 0.5 or 0.9; 30 values of α between 10⁻³ and 10¹) were chosen by nested cross-validation split by cell line (10 outer and 5 inner folds). Genes were eligible when their Chronos score was below −1 in at least two lines and above −0.2 in at least two lines. Models with an out-of-fold Pearson *r* > 0.2 and FDR < 0.001 (317 genes) were refitted on all lines and used here. scRNA-seq cells of the harmonized states were grouped by sample and state, and each group with at least 25 cells was divided at random into metacells of 25 cells (at most 20 per group), whose raw counts were summed, normalized to 10,000 counts and log1p-transformed before prediction^42^. As a positive control, per-sample mean predictions for MDM2 and CDK4 in malignant metacells (tumor states and S01, S03 and S06) were compared between LPS and IS and the other histologies (one-sided Mann-Whitney *U* test). Predicted gene effects were displayed against the DepMap Chronos gene effects of 1,186 reference cell lines (DepMap Release 25Q3).

### Statistics and reproducibility

Statistical tests are described in the relevant sections and figure legends. Tests were two-sided unless stated otherwise. Analyses were performed in Python 3.11 with NumPy, pandas, SciPy^83^, scikit-learn^82^, Scanpy^78^, AnnData, Squidpy^88^, scvi-tools^27^, infercnvpy^85^, CellCharter^40^, GSEApy^36^ and cytotrace2-py^39^. Exact versions are listed in the code repository. Reproducibility was assessed by rerunning each step. The following reproduced exactly: retraining of scVI (latent space, embedding and clusters), the spatial Leiden clustering, each harmonization seed when run single-threaded, the consensus state assignment and inferCNV calls. CytoTRACE2 scores agreed closely (r > 0.99999; 99.4% of cells within 10^-6^). The resolVI latent space recomputed from the saved model agreed within numerical tolerance (per-dimension *r* ≥ 0.99999999); resolVI training itself was not repeated. CellCharter niches were not reproduced on refitting (adjusted Rand index 0.58 after label matching), so the saved niche assignment was used. All downstream analyses were recomputed from these saved objects.

## Data availability

The scRNA-seq data analyzed in this study are publicly available from the Gene Expression Omnibus under accessions GSE140819, GSE149201, GSE152048, GSE162115, GSE162454, GSE168664, GSE173682, GSE174376, GSE179033, GSE183308, GSE184118, GSE186344, GSE195709, GSE207399, GSE210750, GSE212341, GSE212527, GSE212964, GSE221493, GSE234187, GSE237070, GSE237628, GSE243380, GSE250523, GSE254762, GSE261693, GSE263521, GSE263522, GSE268835, GSE270231, GSE277083, GSE279852 and GSE299023 (Supplementary Table 1). DepMap CRISPR gene-effect data are available from the DepMap portal (https://depmap.org). Singular G4X spatial transcriptomic zarr files with proseg segmentation and high-resolution fluorescent H&E images have been deposited in GEO and will be made publicly available upon publication.

## Code availability

Code to reproduce all analyses and figures will be made publicly available at https://github.com/delittolab/sarcoma_atlas upon publication.

## Acknowledgements

Funding sources include NIH grants R37CA311069 (D.D.), R01GM136659 (M.T.L.), R01AR081343 (M.T.L.), R01DE032677 (M.T.L.), U24DE029463 (M.T.L.) and the NIH Loan Repayment Program (D.D., D.S.F.). Additional funding was provided by the Damon Runyon Cancer Research Foundation (D.D., M.T.L.), the American Cancer Society (D.D.), the John and Marva Warnock Faculty Scholar Award (D.D.), the Advanced Residency Training at Stanford Program (M.K.), the Transplant Tissue Engineering Center of Excellence at Stanford University (M.K., J.P.A.), the Stanford Medical Scholars Research Program (B.R., R.B.), the California Institute for Regenerative Medicine and the Hagey Laboratory for Pediatric Regenerative Medicine. The work was also supported by the Divisions of General Surgery and of Plastic Surgery, Department of Surgery, School of Medicine, Stanford University. We would also like to acknowledge contributions of the Singular team, especially the guidance from Jordan Williams. This work was supported by the Stanford Functional Genomics Facility and Stanford Cancer Institute. Computing for this project was performed on the Stanford SCG Bioinformatics Cluster (RRID:SCR_026876), owned by the Stanford Genomics Bioinformatics Service Center (RRID:SCR_023340) and operated by Stanford Research Computing (RRID:SCR_023413).

## Author contributions

D.D. conceived and supervised the project. M.K., V.E.S., Y.W., R.A.B.F., R.B., B.R., J.M.L. and K.A.Y. designed and conducted the experiments, analyzed the data, and wrote the manuscript. M.J., J.P.A., R.F.R.T., C.G., and C.-H.H. helped analyze the data. A.G. and A.T. performed experiments. A.E.D. and P.Y.X. contributed to manuscript and figure preparation. B.J.S., A.R.K., G.A.P., J.A.N., G.W.C., M.M.L., D.S.F., M.v.d.R., B. L. and M.T.L. provided conceptual inputs for the paper and contributed to manuscript review. All authors read and approved the final manuscript.

---

**Extended Data Fig. 1:**
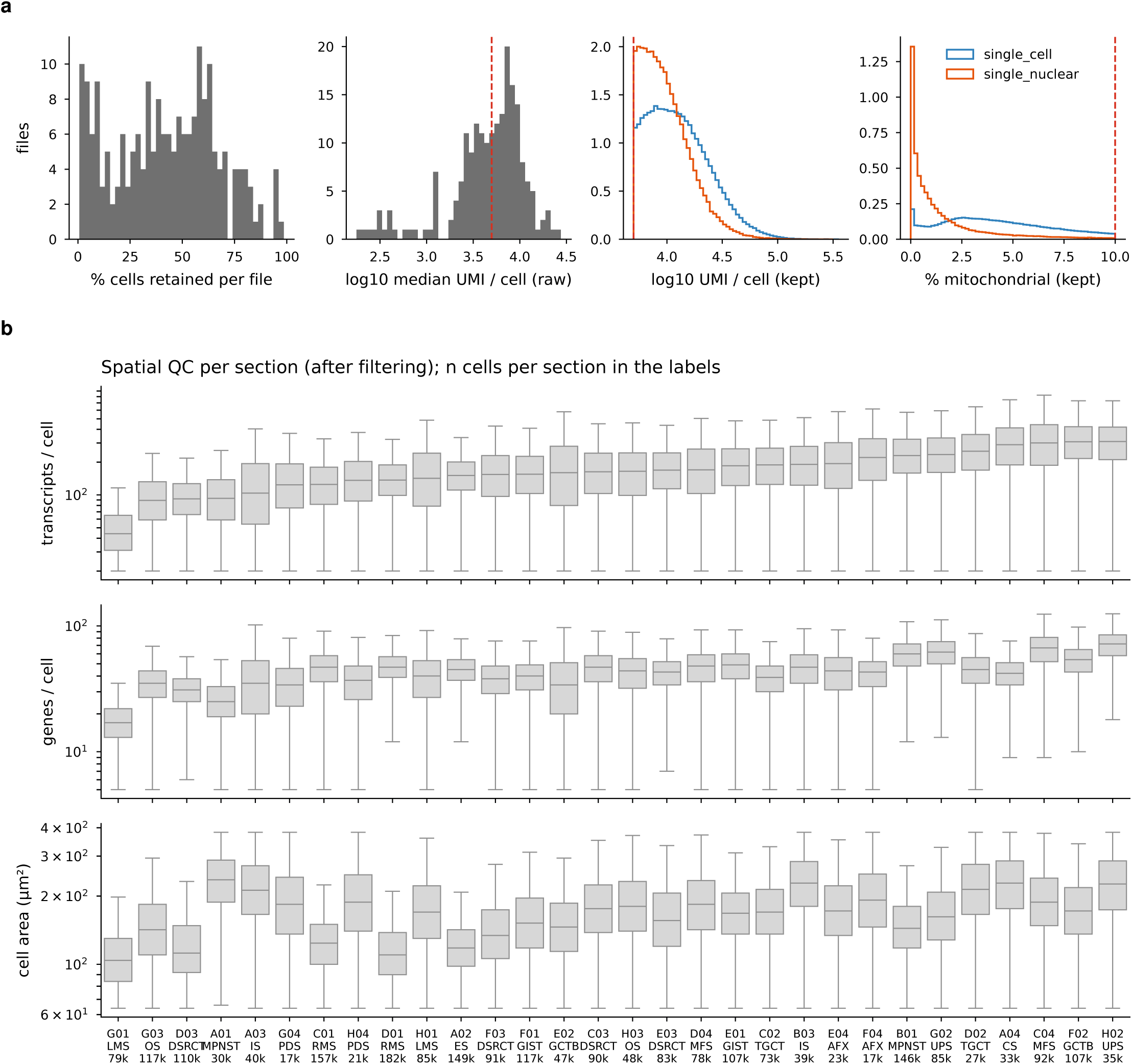
Quality control. **a**, scRNA-seq (202 sample files from 33 GEO series): cells retained per file, median UMIs per cell before quality control, and UMIs and mitochondrial fraction of retained cells by chemistry. Cells were kept with at least 5,000 UMIs, at least 500 genes and less than 10% mitochondrial reads (1,961,996 to 609,703 cells). **b**, G4X spatial data (30 of 32 sections; B02 and B04 failed run quality control): transcripts, genes and cell area per cell after quality control, by section (labels: section, histology, cells). Cells were kept with at least 20 transcripts and at least 5 genes (2,569,355 to 2,453,857 cells) and then with an area between the 0.5th and 95th percentiles of the remaining cells (64-382 µm^2^; 2,453,857 to 2,324,891 cells).

**Extended Data Fig. 2:**
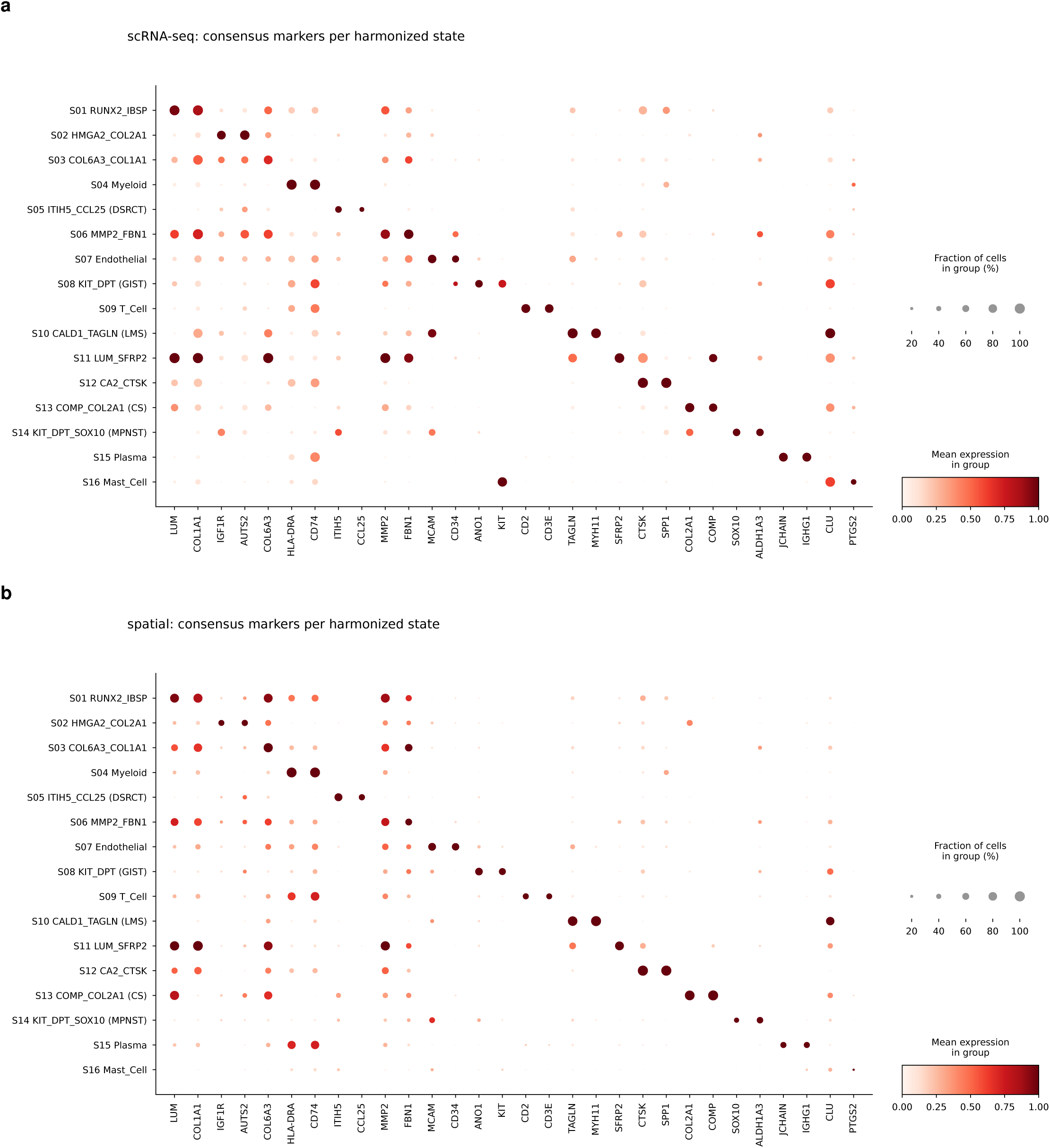
Consensus markers of the harmonized states. **a**, scRNA-seq and **b**, spatial data. Columns, the top two consensus markers of each state that are on the 347-gene panel (computed in both modalities); rows, states in numbered order. Dot size, fraction of the state’s cells expressing the gene; color, mean log-normalized expression scaled 0-1 per gene.

**Extended Data Fig. 3:**
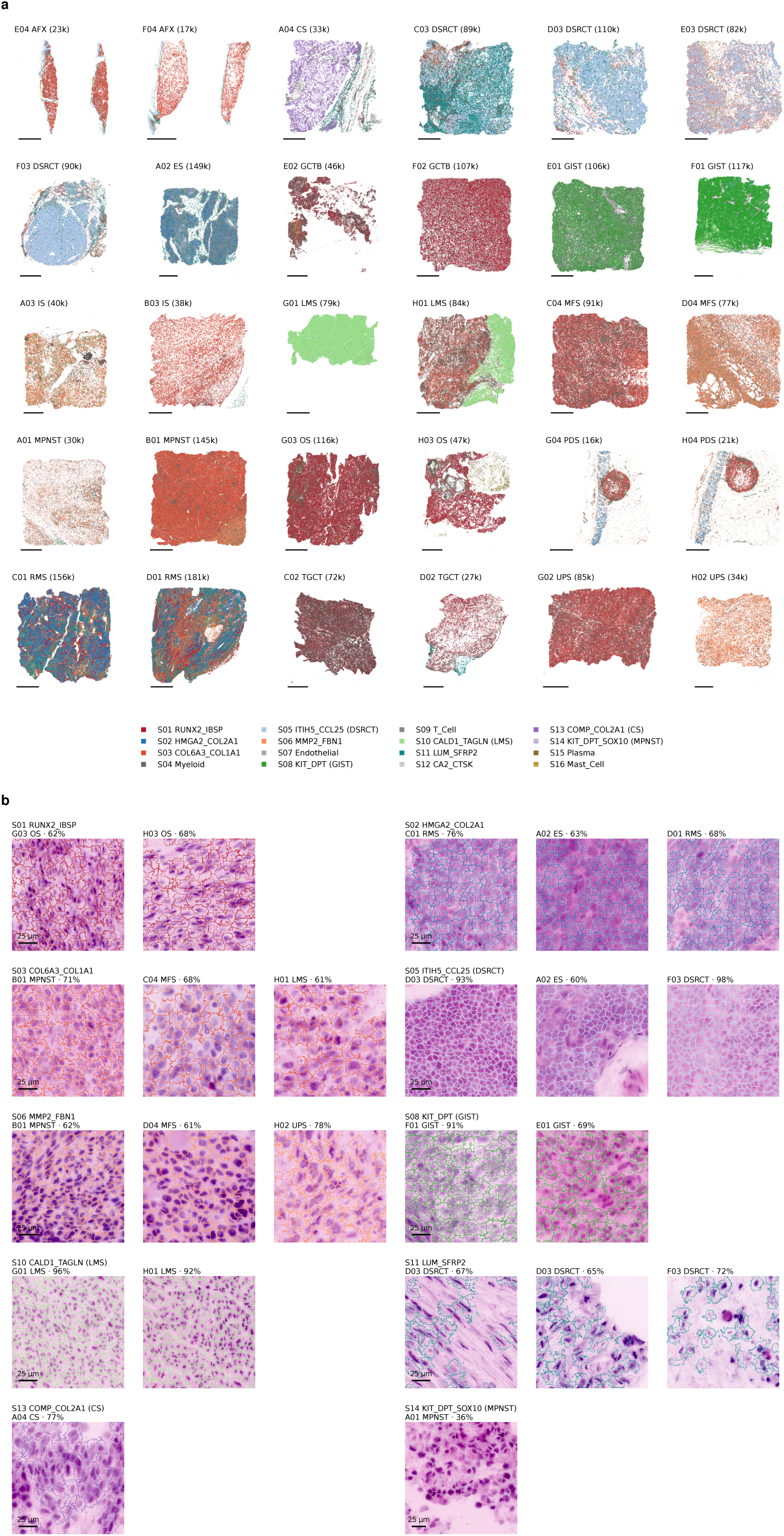
G4X sections and a morphology gallery of the cell states. **a**, All 30 G4X sections (ordered by histology; label: section, histology, thousands of cells after quality control), cells at their centroid positions colored by harmonized state. Scale bars, 1 mm. **b**, Up to three windows per myofibroblast-like and tumor state (H&E with the proseg outlines of the state’s cells), the best window of up to three different sections, preferring different histologies, selected as in Fig. 2d. Labels: section, histology and fraction of the window’s cells in the state. Scale bars, 25 µm.

**Extended Data Fig. 4:**
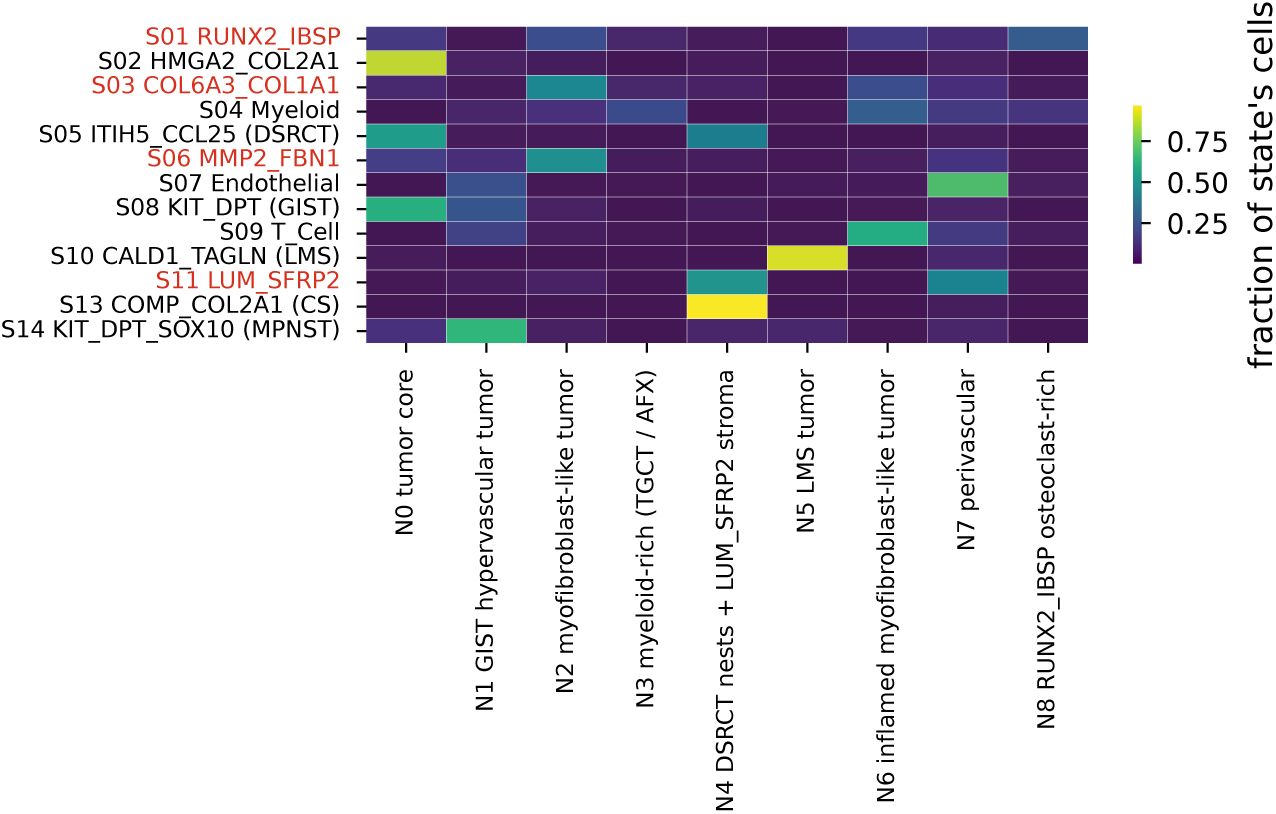
Harmonized states across CellCharter niches. Fraction of each spatial state’s cells in each of the nine CellCharter niches (myofibroblast-like states in red). Niche names as in Fig. 6.

**Extended Data Fig. 5:**
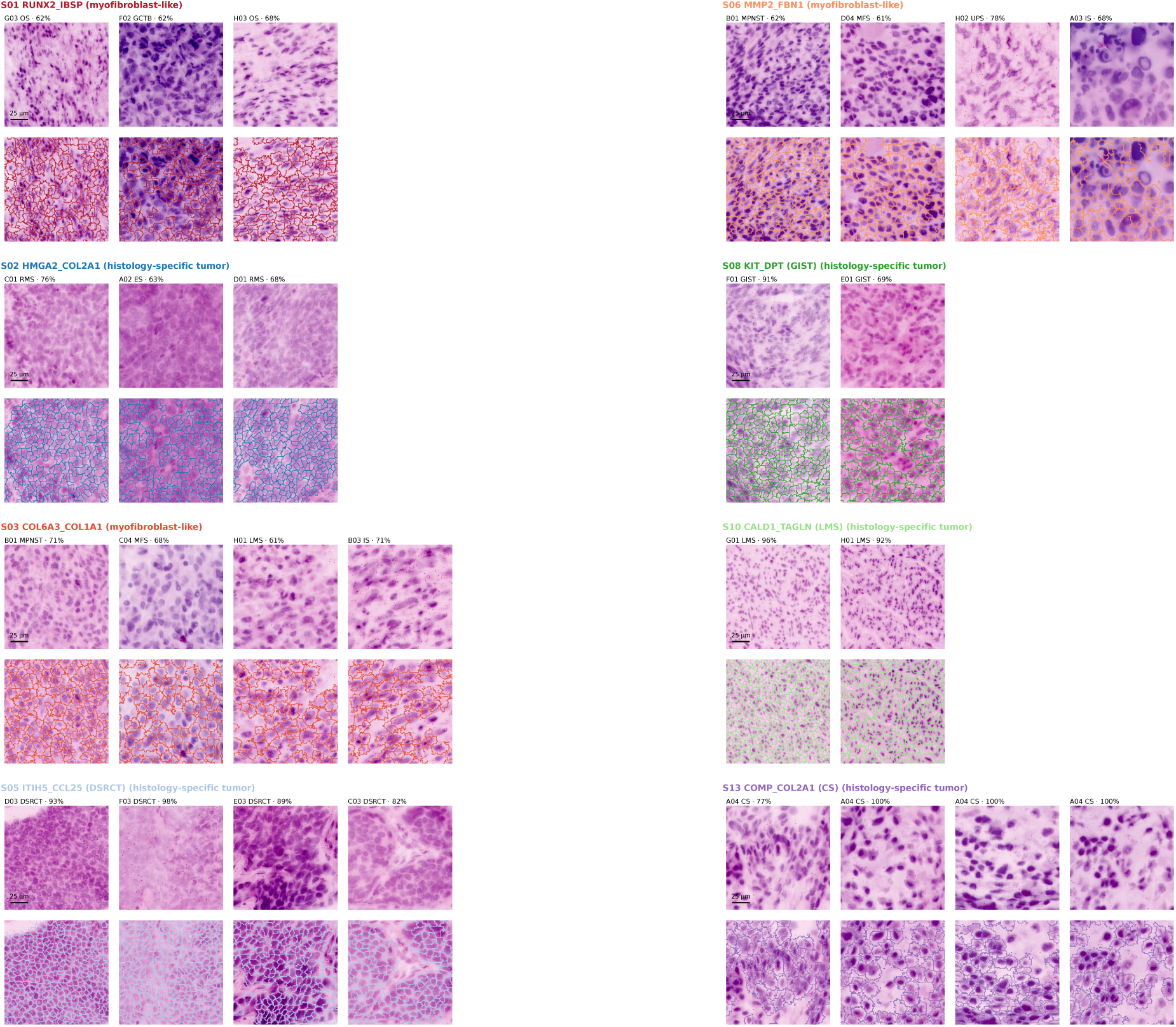
H&E morphology atlas of the malignant myofibroblast-like and tumor states. For each state (numbered order), the 150 µm x 150 µm window with the most cells of the state in each section, from up to six sections, different histologies first; H&E (top) and H&E with the state’s cells outlined (bottom). Scale bars, 25 µm.

