## Supplementary Data 1 for "A Malignant Myofibroblast-Like Cell State Shared Across Sarcoma Histologies with Unique Functional Vulnerabilities"

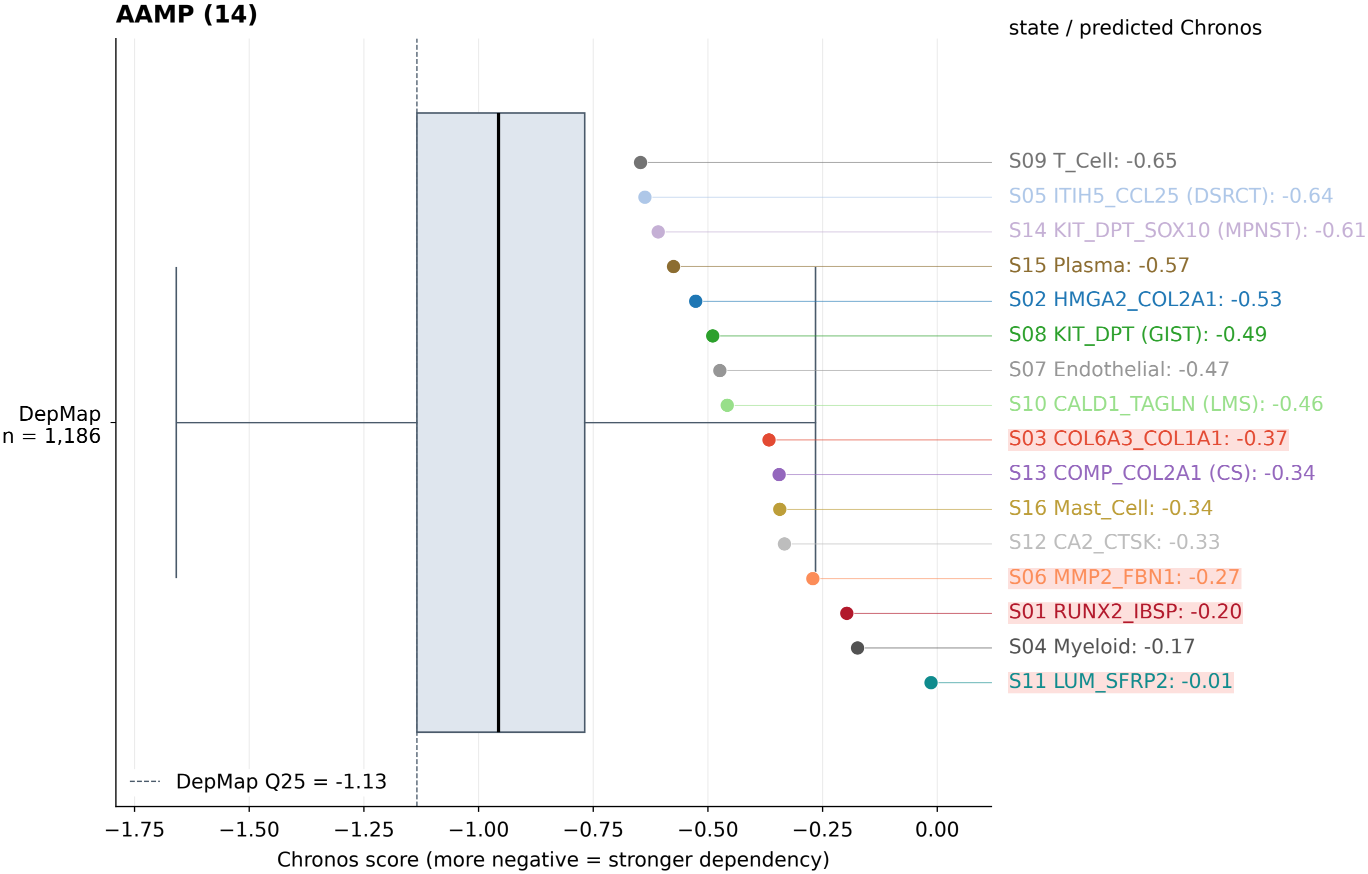

AAMP (14)
state / predicted Chronos
DepMap
n = 1,186
S09 T_Cell: -0.65
S05 ITIH5_CCL25 (DSRCT): -0.64
S14 KIT_DPT_SOX10 (MPNST): -0.61
S15 Plasma: -0.57
S02 HMGA2_COL2A1: -0.53
S08 KIT_DPT (GIST): -0.49
S07 Endothelial: -0.47
S10 CALD1_TAGLN (LMS): -0.46
S03 COL6A3_COL1A1: -0.37
S13 COMP_COL2A1 (CS): -0.34
S16 Mast_Cell: -0.34
S12 CA2_CTSK: -0.33
S06 MMP2_FBN1: -0.27
S01 RUNX2_IBSP: -0.20
S04 Myeloid: -0.17
S11 LUM_SFRP2: -0.01
DepMap Q25 = -1.13
−1.75 −1.50 −1.25 −1.00 −0.75 −0.50 −0.25 0.00
Chronos score (more negative = stronger dependency)

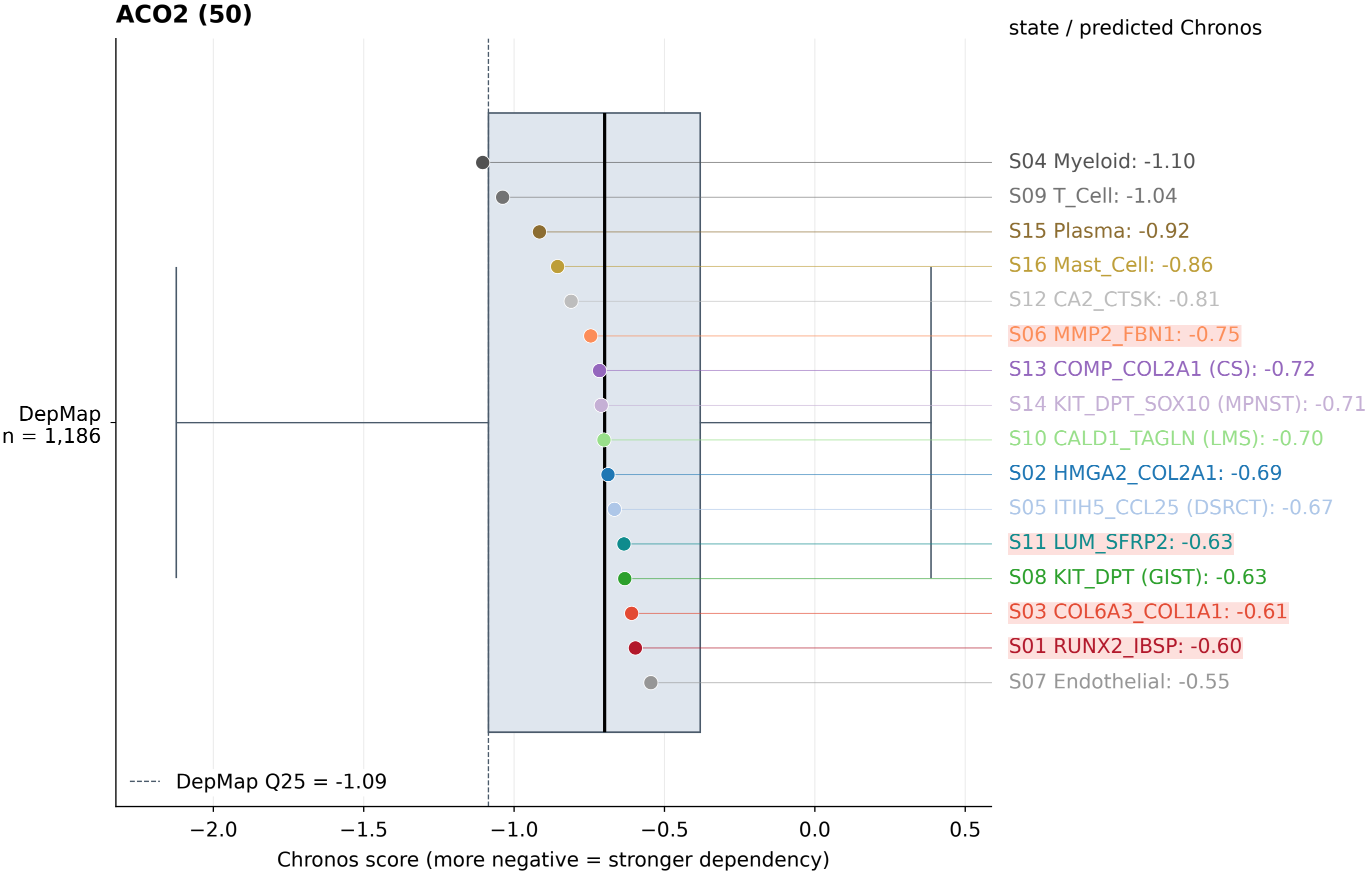

ACO2 (50)
state / predicted Chronos
S04 Myeloid: -1.10
S09 T_Cell: -1.04
S15 Plasma: -0.92
S16 Mast_Cell: -0.86
S12 CA2_CTSK: -0.81
S06 MMP2_FBN1: -0.75
S13 COMP_COL2A1 (CS): -0.72
S14 KIT_DPT_SOX10 (MPNST): -0.71
S10 CALD1_TAGLN (LMS): -0.70
S02 HMGA2_COL2A1: -0.69
S05 ITIH5_CCL25 (DSRCT): -0.67
S11 LUM_SFRP2: -0.63
S08 KIT_DPT (GIST): -0.63
S03 COL6A3_COL1A1: -0.61
S01 RUNX2_IBSP: -0.60
S07 Endothelial: -0.55
DepMap
n = 1,186
DepMap Q25 = -1.09
−2.0
−1.5
−1.0
−0.5
0.0
0.5
Chronos score (more negative = stronger dependency)

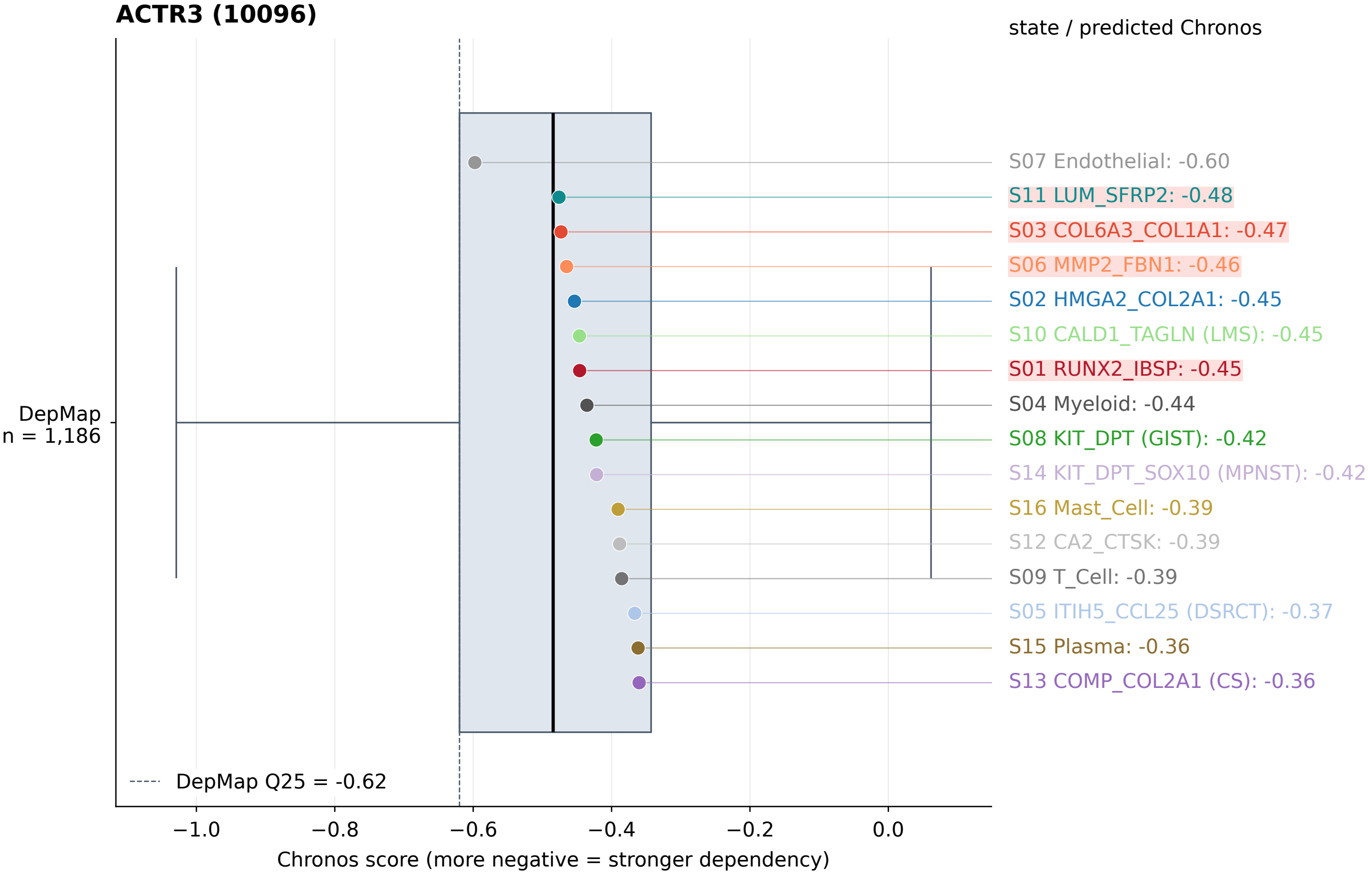

ACTR3 (10096)
state / predicted Chronos
S07 Endothelial: -0.60
S11 LUM_SFRP2: -0.48
S03 COL6A3_COL1A1: -0.47
S06 MMP2_FBN1: -0.46
S02 HMGA2_COL2A1: -0.45
S10 CALD1_TAGLN (LMS): -0.45
S01 RUNX2_IBSP: -0.45
S04 Myeloid: -0.44
S08 KIT_DPT (GIST): -0.42
S14 KIT_DPT_SOX10 (MPNST): -0.42
S16 Mast_Cell: -0.39
S12 CA2_CTSK: -0.39
S09 T_Cell: -0.39
S05 ITIH5_CCL25 (DSRCT): -0.37
S15 Plasma: -0.36
S13 COMP_COL2A1 (CS): -0.36
DepMap
n = 1,186
DepMap Q25 = -0.62
−1.0
−0.8
−0.6
−0.4
−0.2
0.0
Chronos score (more negative = stronger dependency)

### ADSL (158)

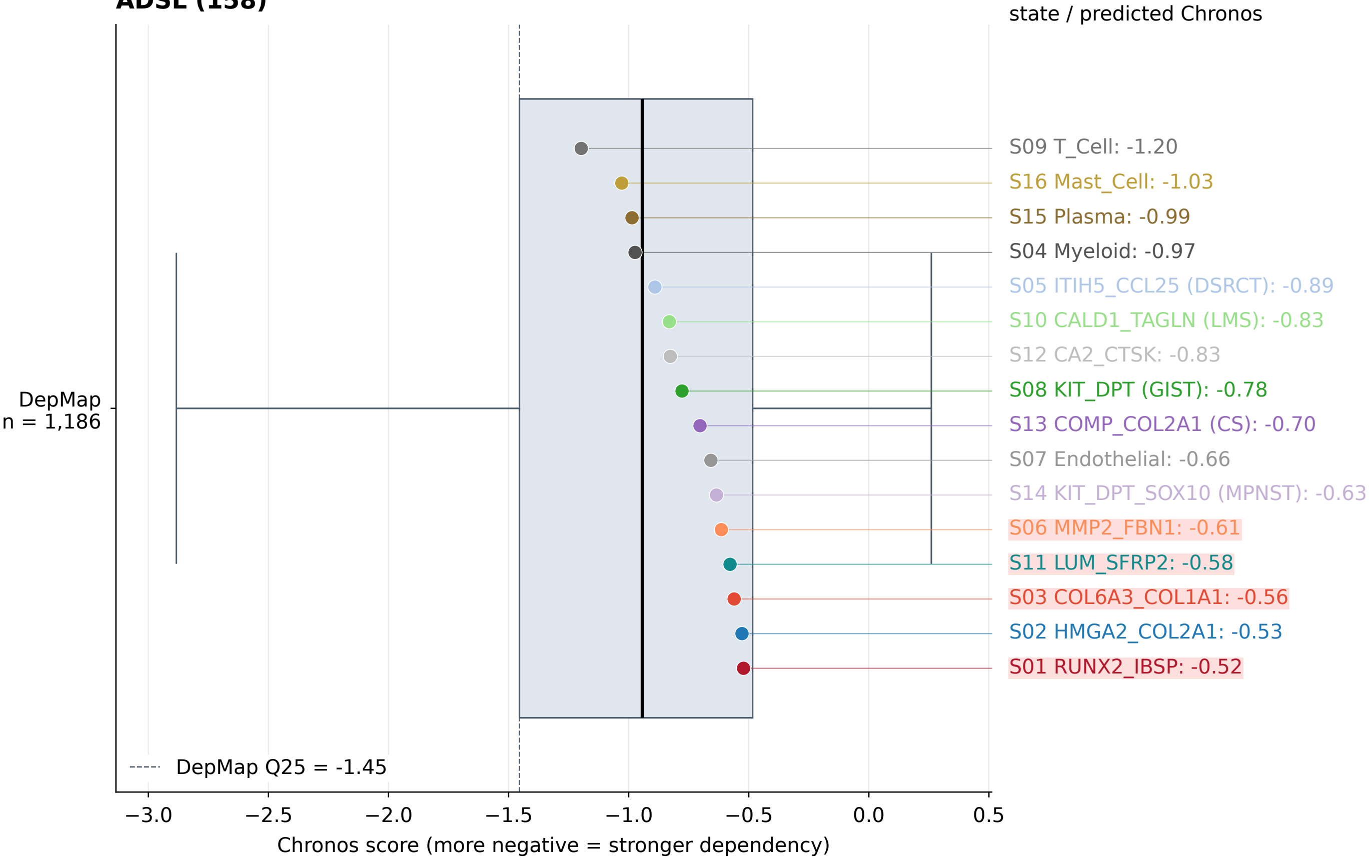

state / predicted Chronos
S09 T_Cell: -1.20
S16 Mast_Cell: -1.03
S15 Plasma: -0.99
S04 Myeloid: -0.97
S05 ITIH5_CCL25 (DSRCT): -0.89
S10 CALD1_TAGLN (LMS): -0.83
S12 CA2_CTSK: -0.83
S08 KIT_DPT (GIST): -0.78
S13 COMP_COL2A1 (CS): -0.70
S07 Endothelial: -0.66
S14 KIT_DPT_SOX10 (MPNST): -0.63
S06 MMP2_FBN1: -0.61
S11 LUM_SFRP2: -0.58
S03 COL6A3_COL1A1: -0.56
S02 HMGA2_COL2A1: -0.53
S01 RUNX2_IBSP: -0.52
DepMap
n = 1,186
DepMap Q25 = -1.45
−3.0
−2.5
−2.0
−1.5
−1.0
−0.5
0.0
0.5
Chronos score (more negative = stronger dependency)

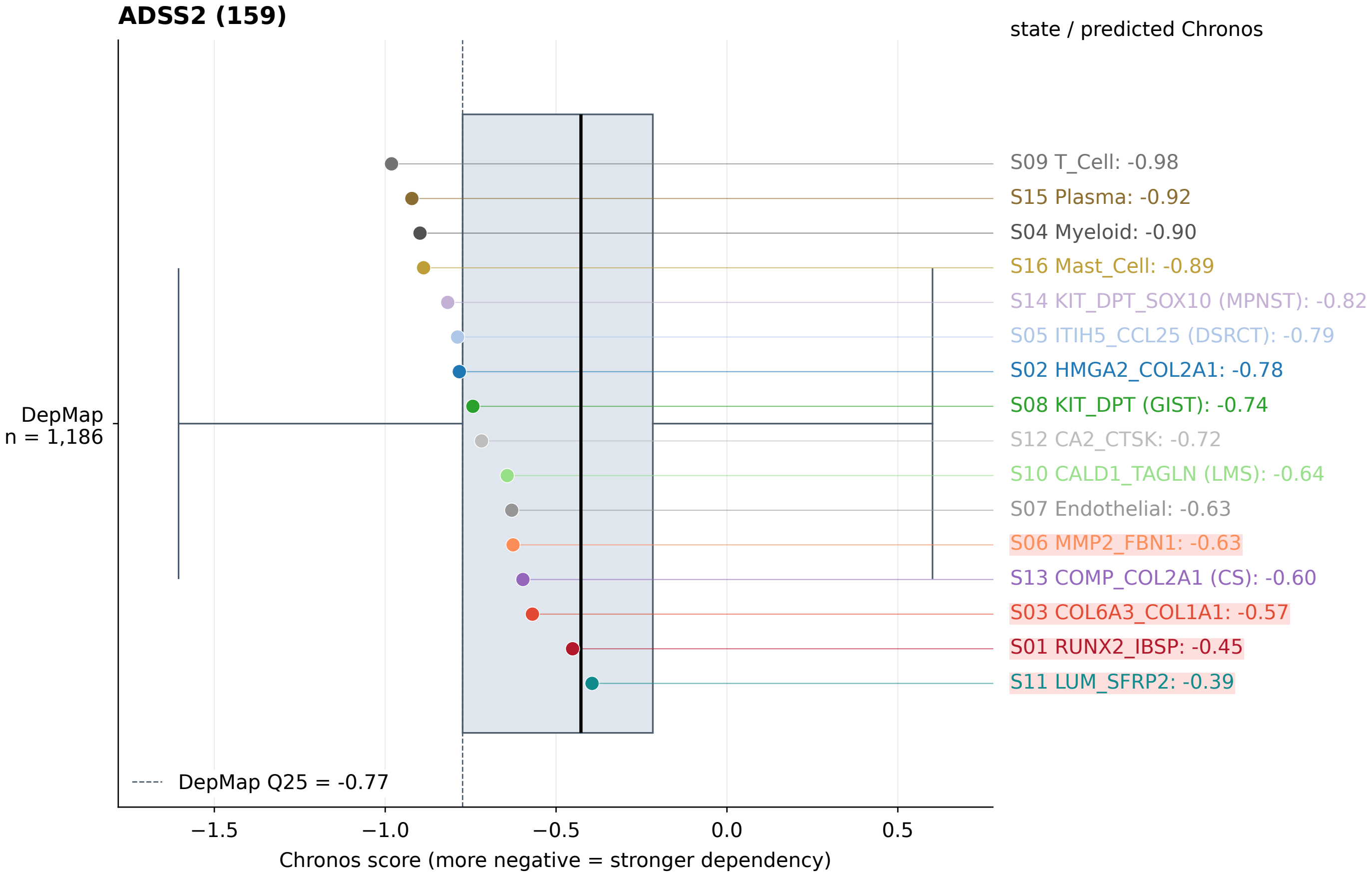

ADSS2 (159)
state / predicted Chronos
S09 T_Cell: -0.98
S15 Plasma: -0.92
S04 Myeloid: -0.90
S16 Mast_Cell: -0.89
S14 KIT_DPT_SOX10 (MPNST): -0.82
S05 ITIH5_CCL25 (DSRCT): -0.79
S02 HMGA2_COL2A1: -0.78
S08 KIT_DPT (GIST): -0.74
S12 CA2_CTSK: -0.72
S10 CALD1_TAGLN (LMS): -0.64
S07 Endothelial: -0.63
S06 MMP2_FBN1: -0.63
S13 COMP_COL2A1 (CS): -0.60
S03 COL6A3_COL1A1: -0.57
S01 RUNX2_IBSP: -0.45
S11 LUM_SFRP2: -0.39
DepMap
n = 1,186
DepMap Q25 = -0.77
−1.5
−1.0
−0.5
0.0
0.5
Chronos score (more negative = stronger dependency)

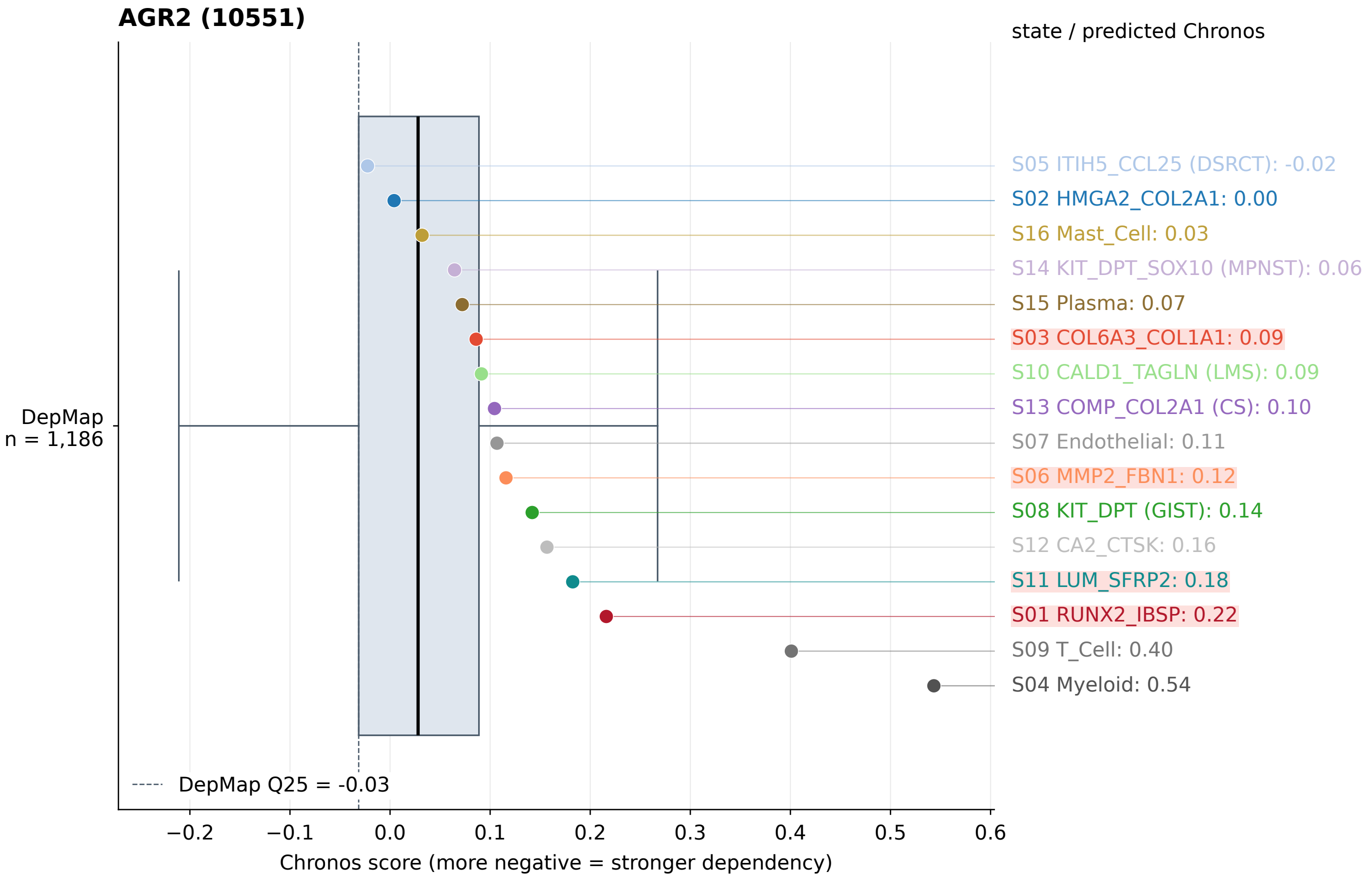

AGR2 (10551)
state / predicted Chronos
S05 ITIH5_CCL25 (DSRCT): -0.02
S02 HMGA2_COL2A1: 0.00
S16 Mast_Cell: 0.03
S14 KIT_DPT_SOX10 (MPNST): 0.06
S15 Plasma: 0.07
S03 COL6A3_COL1A1: 0.09
S10 CALD1_TAGLN (LMS): 0.09
S13 COMP_COL2A1 (CS): 0.10
S07 Endothelial: 0.11
S06 MMP2_FBN1: 0.12
S08 KIT_DPT (GIST): 0.14
S12 CA2_CTSK: 0.16
S11 LUM_SFRP2: 0.18
S01 RUNX2_IBSP: 0.22
S09 T_Cell: 0.40
S04 Myeloid: 0.54
DepMap
n = 1,186
DepMap Q25 = -0.03
−0.2 −0.1 0.0 0.1 0.2 0.3 0.4 0.5 0.6
Chronos score (more negative = stronger dependency)

### AHCY (191)

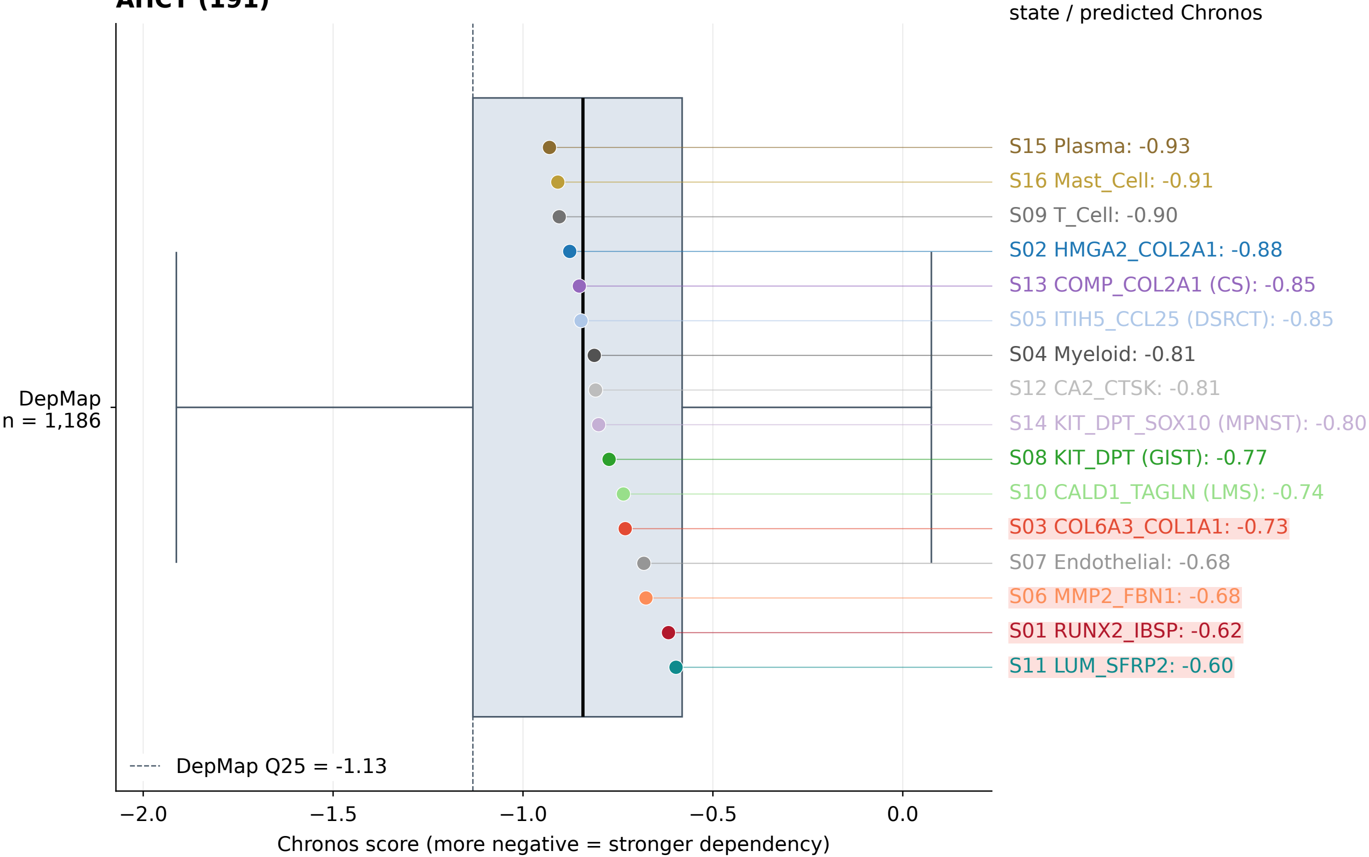

state / predicted Chronos
S15 Plasma: -0.93
S16 Mast_Cell: -0.91
S09 T_Cell: -0.90
S02 HMGA2_COL2A1: -0.88
S13 COMP_COL2A1 (CS): -0.85
S05 ITIH5_CCL25 (DSRCT): -0.85
S04 Myeloid: -0.81
S12 CA2_CTSK: -0.81
S14 KIT_DPT_SOX10 (MPNST): -0.80
S08 KIT_DPT (GIST): -0.77
S10 CALD1_TAGLN (LMS): -0.74
S03 COL6A3_COL1A1: -0.73
S07 Endothelial: -0.68
S06 MMP2_FBN1: -0.68
S01 RUNX2_IBSP: -0.62
S11 LUM_SFRP2: -0.60
DepMap
n = 1,186
DepMap Q25 = -1.13
−2.0
−1.5
−1.0
−0.5
0.0
Chronos score (more negative = stronger dependency)

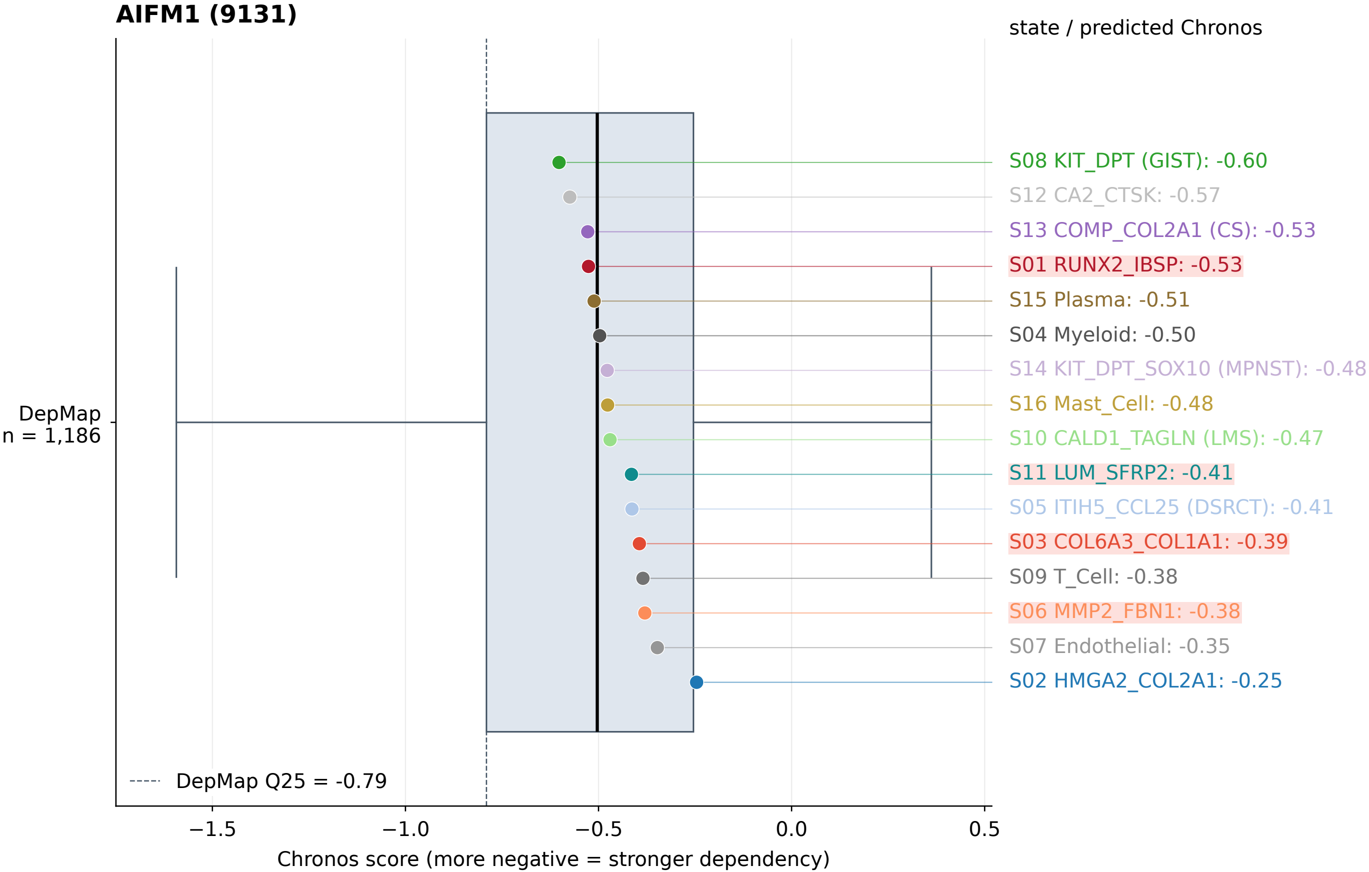
AIFM1 (9131)
state / predicted Chronos
S08 KIT_DPT (GIST): -0.60
S12 CA2_CTSK: -0.57
S13 COMP_COL2A1 (CS): -0.53
S01 RUNX2_IBSP: -0.53
S15 Plasma: -0.51
S04 Myeloid: -0.50
S14 KIT_DPT_SOX10 (MPNST): -0.48
S16 Mast_Cell: -0.48
S10 CALD1_TAGLN (LMS): -0.47
S11 LUM_SFRP2: -0.41
S05 ITIH5_CCL25 (DSRCT): -0.41
S03 COL6A3_COL1A1: -0.39
S09 T_Cell: -0.38
S06 MMP2_FBN1: -0.38
S07 Endothelial: -0.35
S02 HMGA2_COL2A1: -0.25
DepMap
n = 1,186
DepMap Q25 = -0.79
−1.5
−1.0
−0.5
0.0
0.5
Chronos score (more negative = stronger dependency)

### ALG14 (199857)

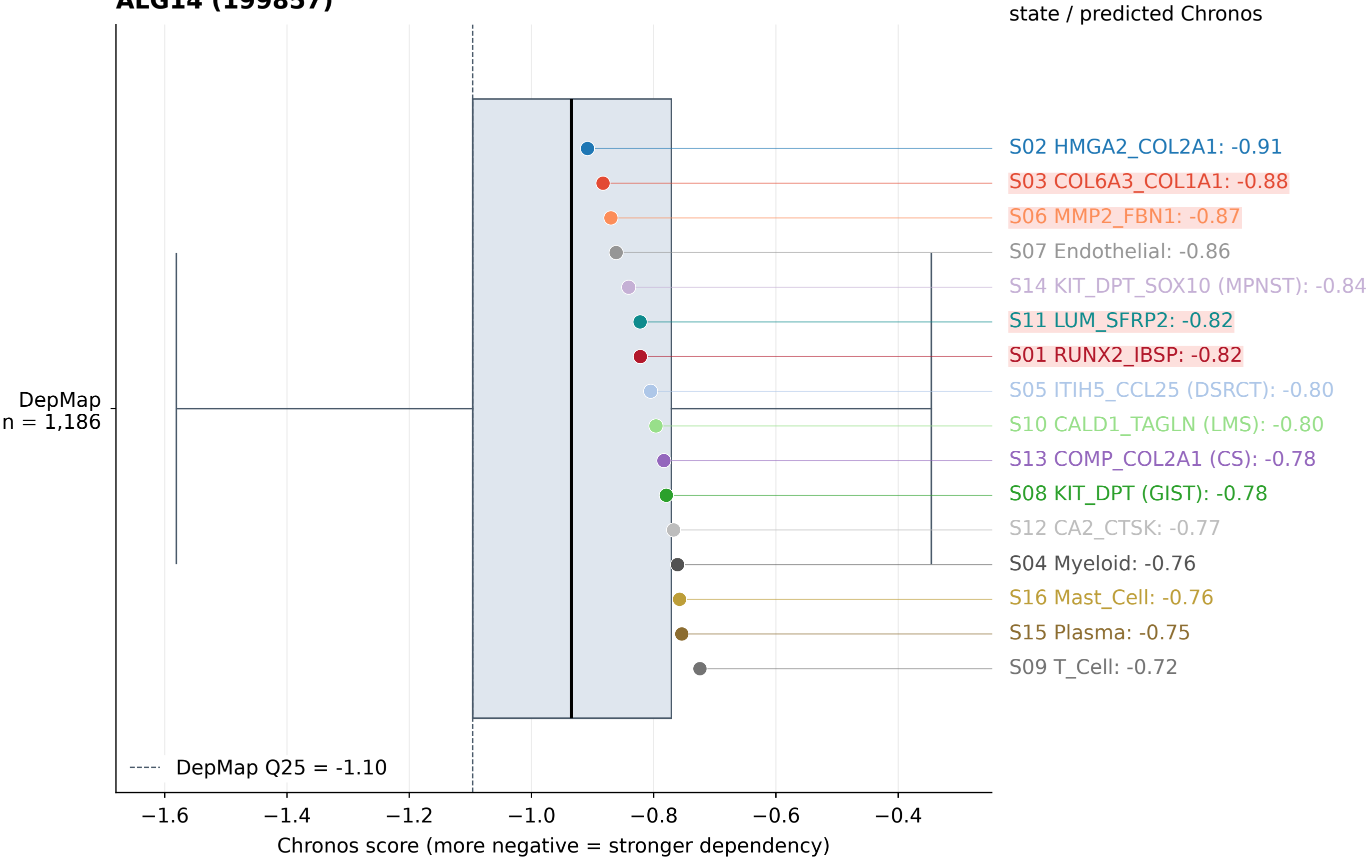

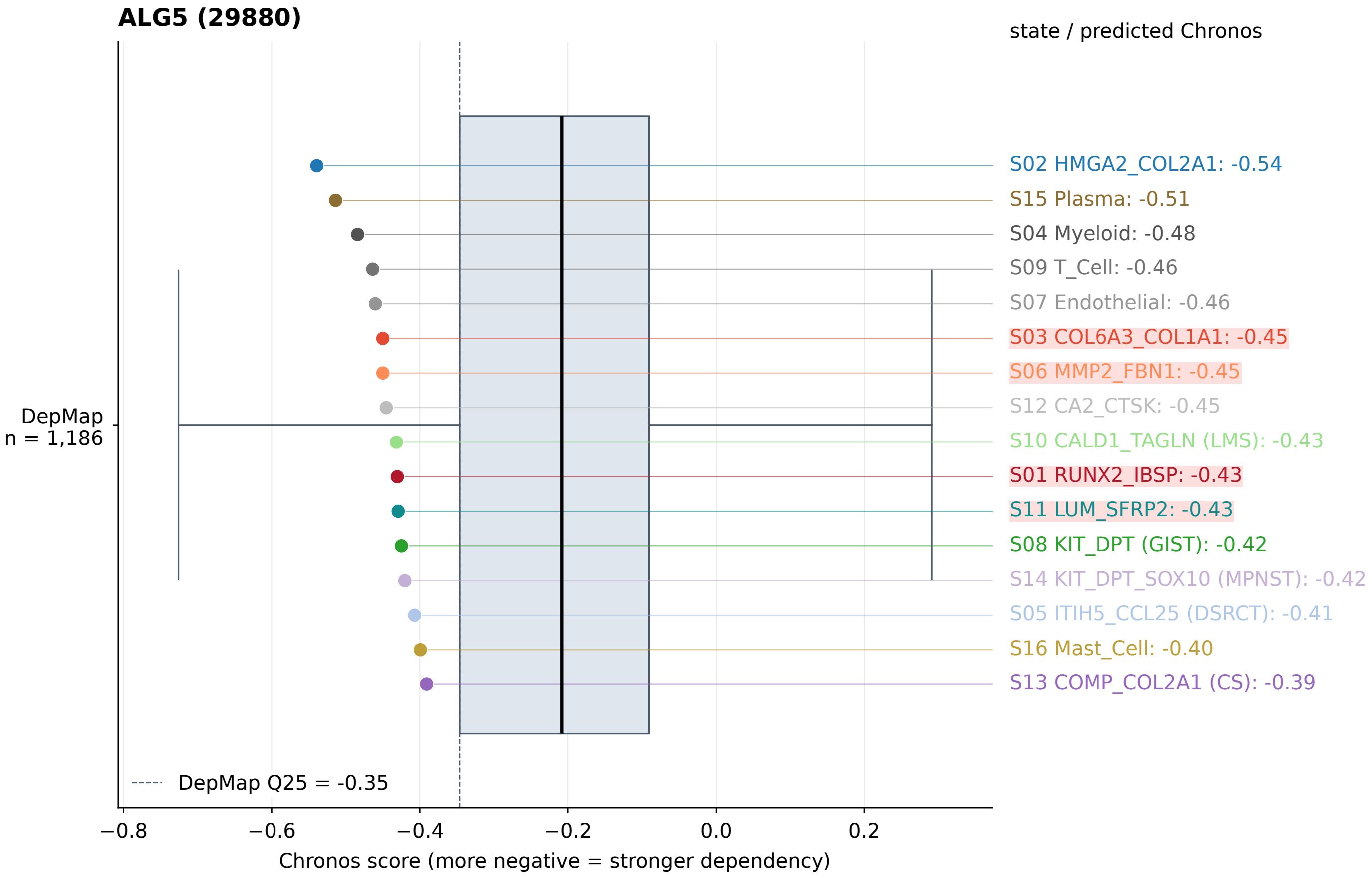

ALG5 (29880)
state / predicted Chronos
S02 HMGA2_COL2A1: -0.54
S15 Plasma: -0.51
S04 Myeloid: -0.48
S09 T_Cell: -0.46
S07 Endothelial: -0.46
S03 COL6A3_COL1A1: -0.45
S06 MMP2_FBN1: -0.45
S12 CA2_CTSK: -0.45
S10 CALD1_TAGLN (LMS): -0.43
S01 RUNX2_IBSP: -0.43
S11 LUM_SFRP2: -0.43
S08 KIT_DPT (GIST): -0.42
S14 KIT_DPT_SOX10 (MPNST): -0.42
S05 ITIH5_CCL25 (DSRCT): -0.41
S16 Mast_Cell: -0.40
S13 COMP_COL2A1 (CS): -0.39
DepMap
n = 1,186
DepMap Q25 = -0.35
−0.8 −0.6 −0.4 −0.2 0.0 0.2
Chronos score (more negative = stronger dependency)

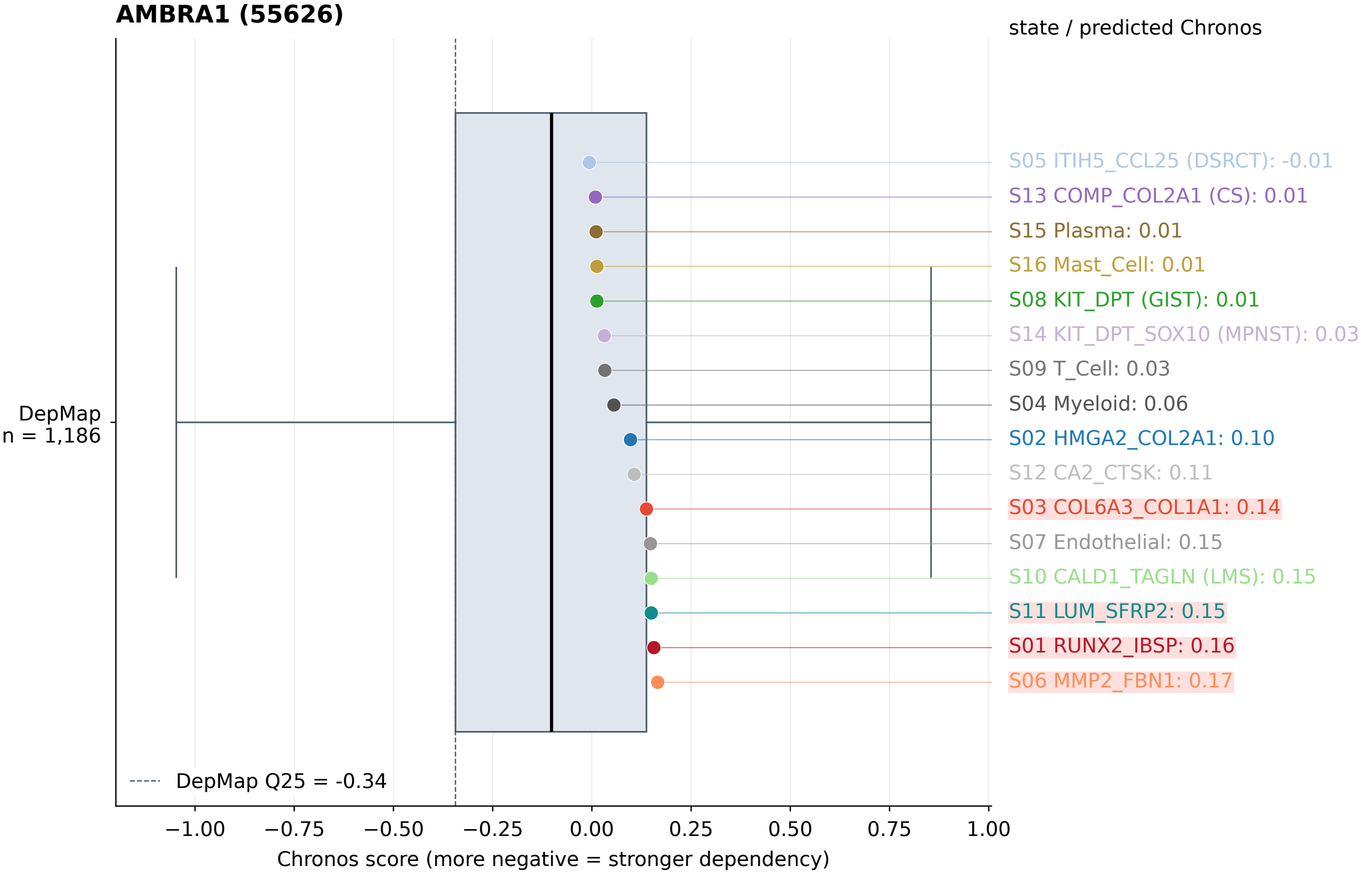

AMBRA1 (55626)
state / predicted Chronos
S05 ITIH5_CCL25 (DSRCT): -0.01
S13 COMP_COL2A1 (CS): 0.01
S15 Plasma: 0.01
S16 Mast_Cell: 0.01
S08 KIT_DPT (GIST): 0.01
S14 KIT_DPT_SOX10 (MPNST): 0.03
S09 T_Cell: 0.03
S04 Myeloid: 0.06
S02 HMGA2_COL2A1: 0.10
S12 CA2_CTSK: 0.11
S03 COL6A3_COL1A1: 0.14
S07 Endothelial: 0.15
S10 CALD1_TAGLN (LMS): 0.15
S11 LUM_SFRP2: 0.15
S01 RUNX2_IBSP: 0.16
S06 MMP2_FBN1: 0.17
DepMap
n = 1,186
DepMap Q25 = -0.34
−1.00 −0.75 −0.50 −0.25 0.00 0.25 0.50 0.75 1.00
Chronos score (more negative = stronger dependency)

# AP2S1 (1175)

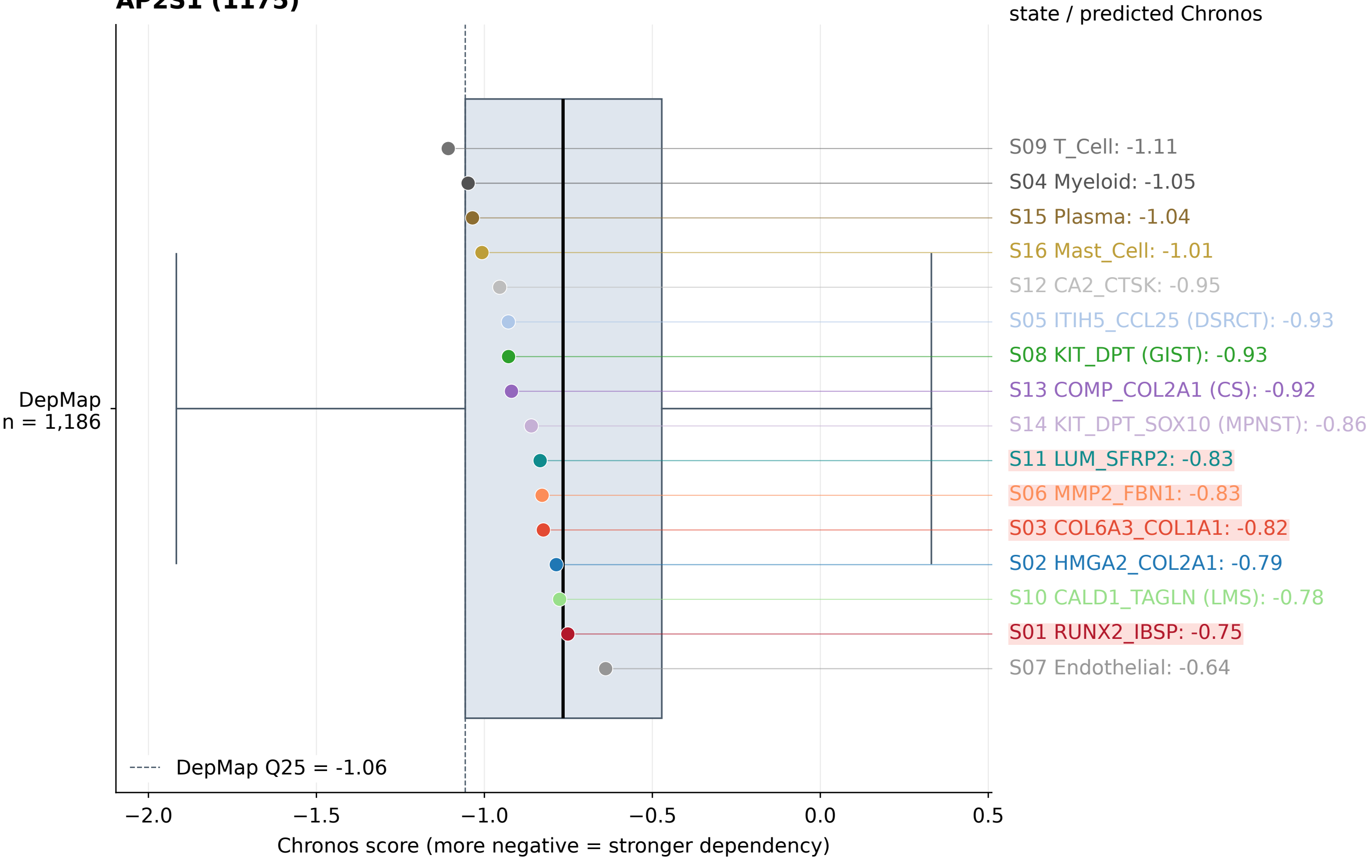

DepMap
n = 1,186
state / predicted Chronos
S09 T_Cell: -1.11
S04 Myeloid: -1.05
S15 Plasma: -1.04
S16 Mast_Cell: -1.01
S12 CA2_CTSK: -0.95
S05 ITIH5_CCL25 (DSRCT): -0.93
S08 KIT_DPT (GIST): -0.93
S13 COMP_COL2A1 (CS): -0.92
S14 KIT_DPT_SOX10 (MPNST): -0.86
S11 LUM_SFRP2: -0.83
S06 MMP2_FBN1: -0.83
S03 COL6A3_COL1A1: -0.82
S02 HMGA2_COL2A1: -0.79
S10 CALD1_TAGLN (LMS): -0.78
S01 RUNX2_IBSP: -0.75
S07 Endothelial: -0.64
DepMap Q25 = -1.06
−2.0
−1.5
−1.0
−0.5
0.0
0.5
Chronos score (more negative = stronger dependency)

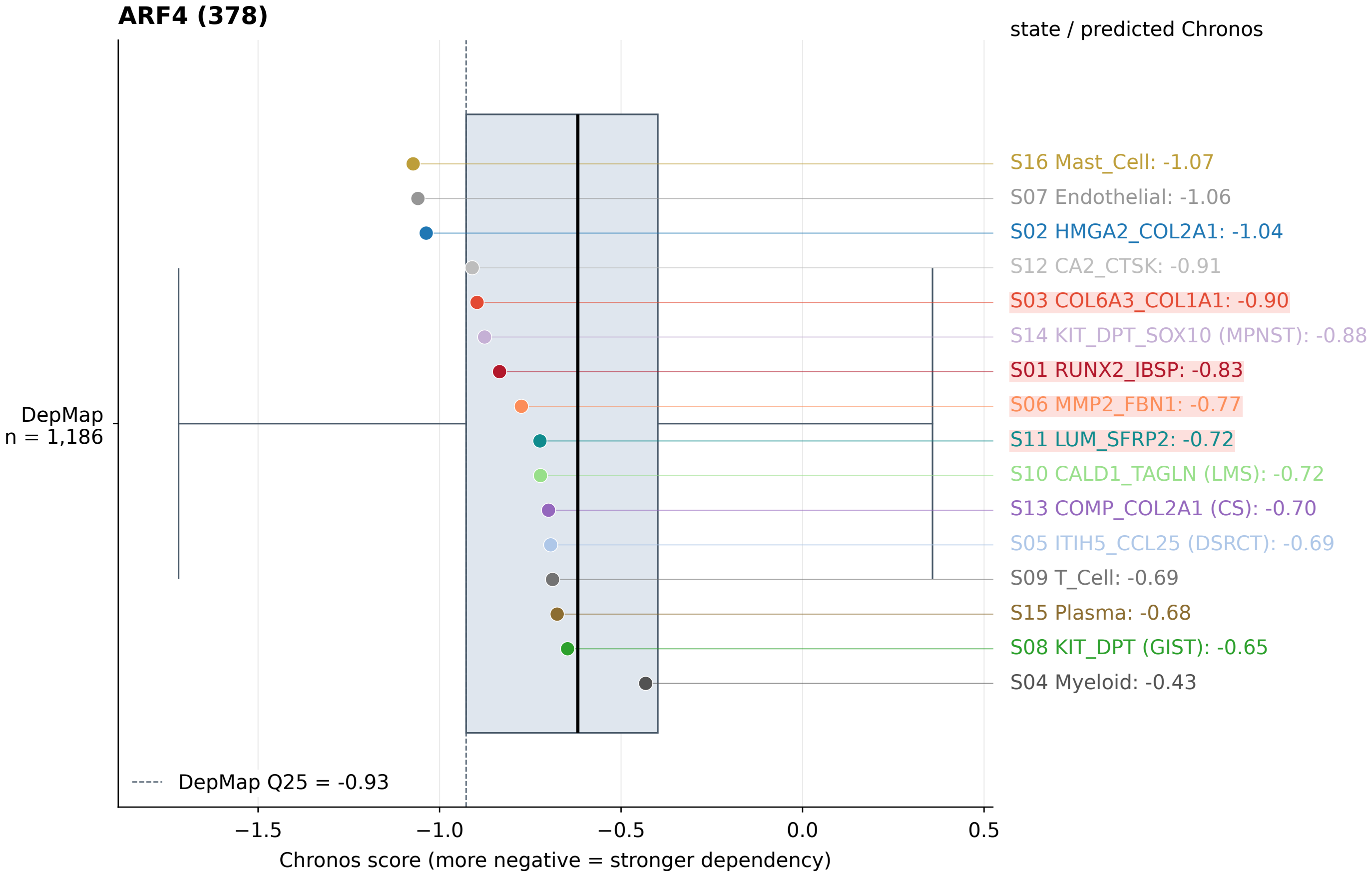

ARF4 (378)
state / predicted Chronos
S16 Mast_Cell: -1.07
S07 Endothelial: -1.06
S02 HMGA2_COL2A1: -1.04
S12 CA2_CTSK: -0.91
S03 COL6A3_COL1A1: -0.90
S14 KIT_DPT_SOX10 (MPNST): -0.88
S01 RUNX2_IBSP: -0.83
S06 MMP2_FBN1: -0.77
S11 LUM_SFRP2: -0.72
S10 CALD1_TAGLN (LMS): -0.72
S13 COMP_COL2A1 (CS): -0.70
S05 ITIH5_CCL25 (DSRCT): -0.69
S09 T_Cell: -0.69
S15 Plasma: -0.68
S08 KIT_DPT (GIST): -0.65
S04 Myeloid: -0.43
DepMap
n = 1,186
DepMap Q25 = -0.93
−1.5
−1.0
−0.5
0.0
0.5
Chronos score (more negative = stronger dependency)

### ARHGAP23 (57636)

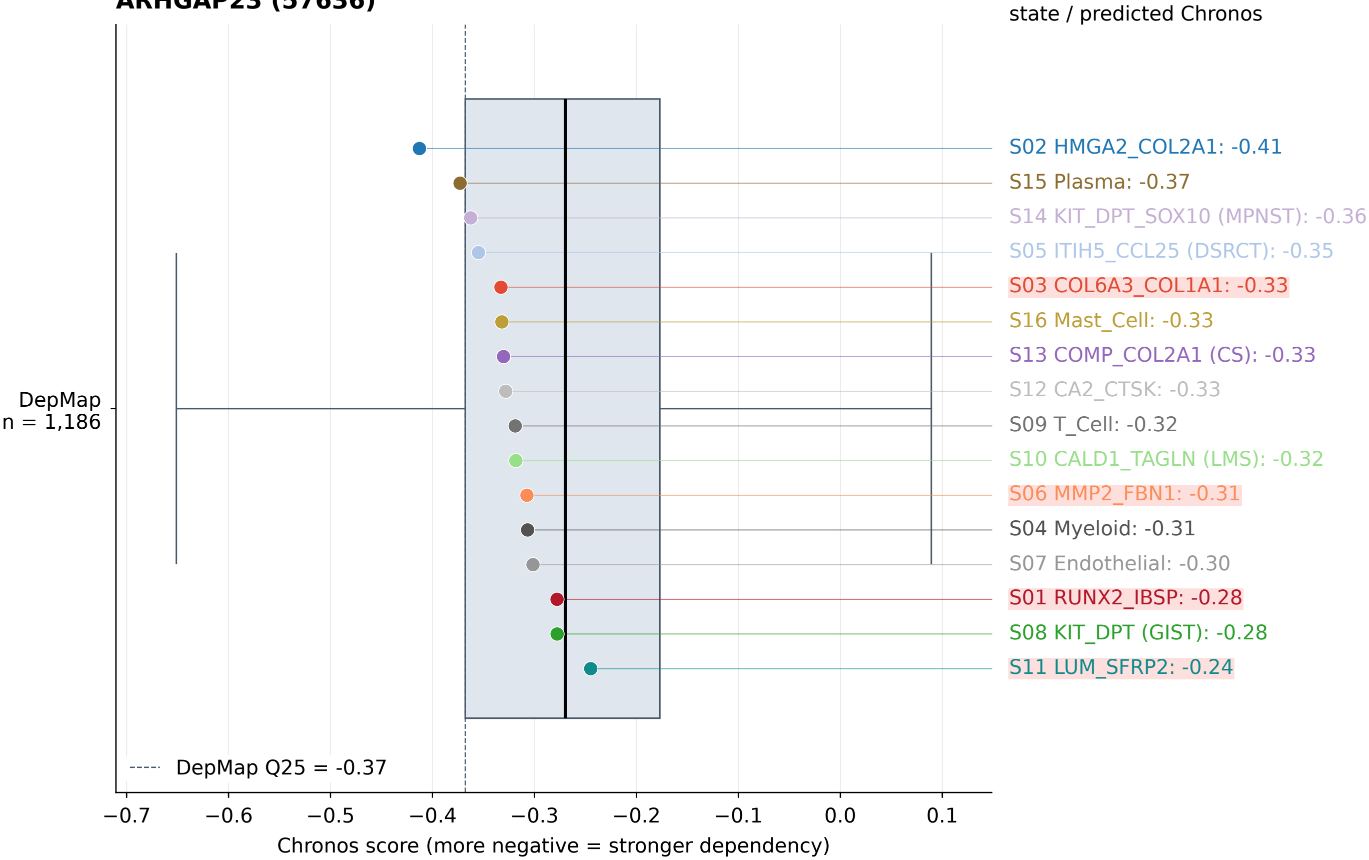

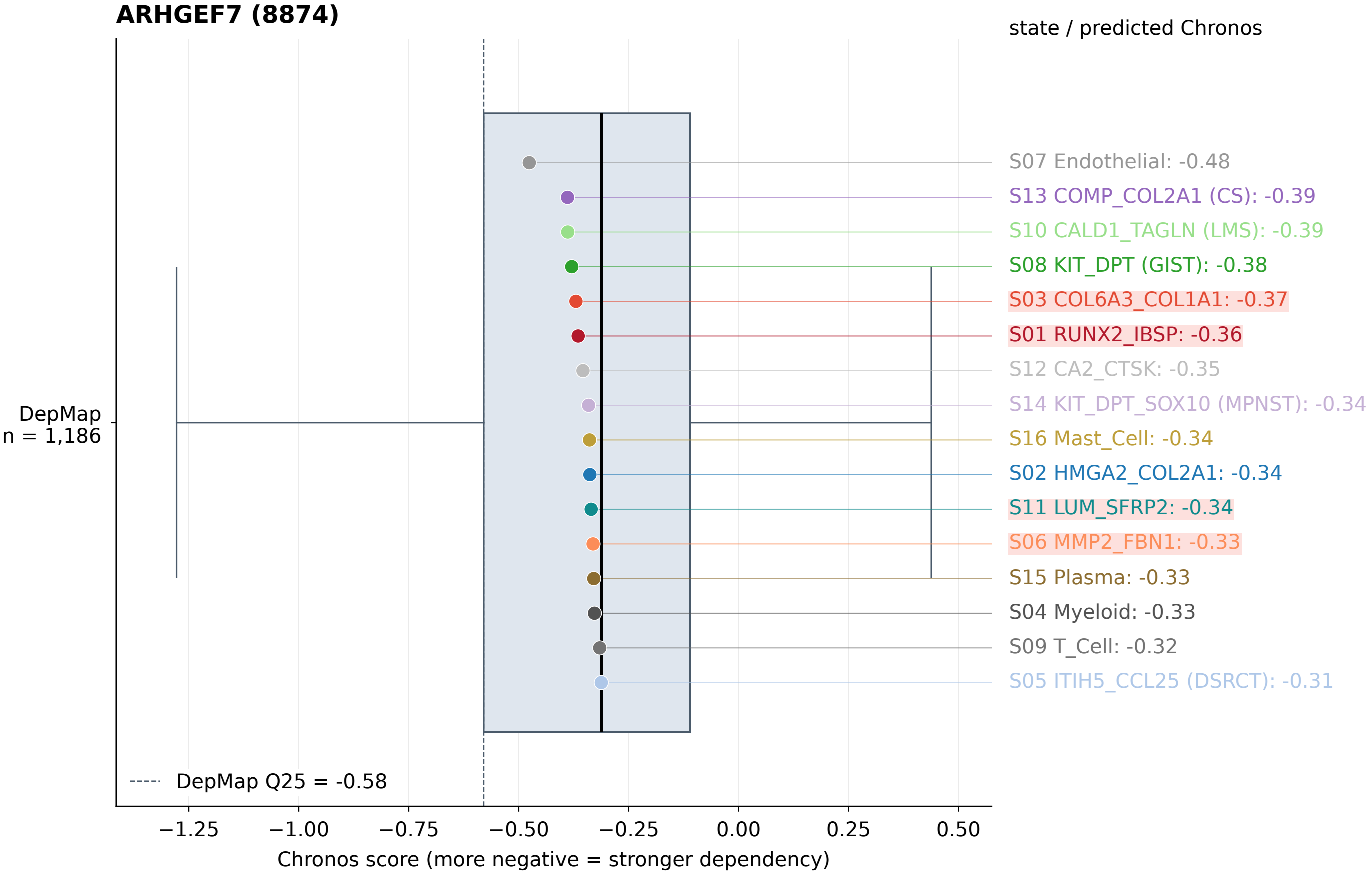

ARHGEF7 (8874)
state / predicted Chronos
S07 Endothelial: -0.48
S13 COMP_COL2A1 (CS): -0.39
S10 CALD1_TAGLN (LMS): -0.39
S08 KIT_DPT (GIST): -0.38
S03 COL6A3_COL1A1: -0.37
S01 RUNX2_IBSP: -0.36
S12 CA2_CTSK: -0.35
S14 KIT_DPT_SOX10 (MPNST): -0.34
S16 Mast_Cell: -0.34
S02 HMGA2_COL2A1: -0.34
S11 LUM_SFRP2: -0.34
S06 MMP2_FBN1: -0.33
S15 Plasma: -0.33
S04 Myeloid: -0.33
S09 T_Cell: -0.32
S05 ITIH5_CCL25 (DSRCT): -0.31
DepMap
n = 1,186
DepMap Q25 = -0.58
−1.25
−1.00
−0.75
−0.50
−0.25
0.00
0.25
0.50
Chronos score (more negative = stronger dependency)

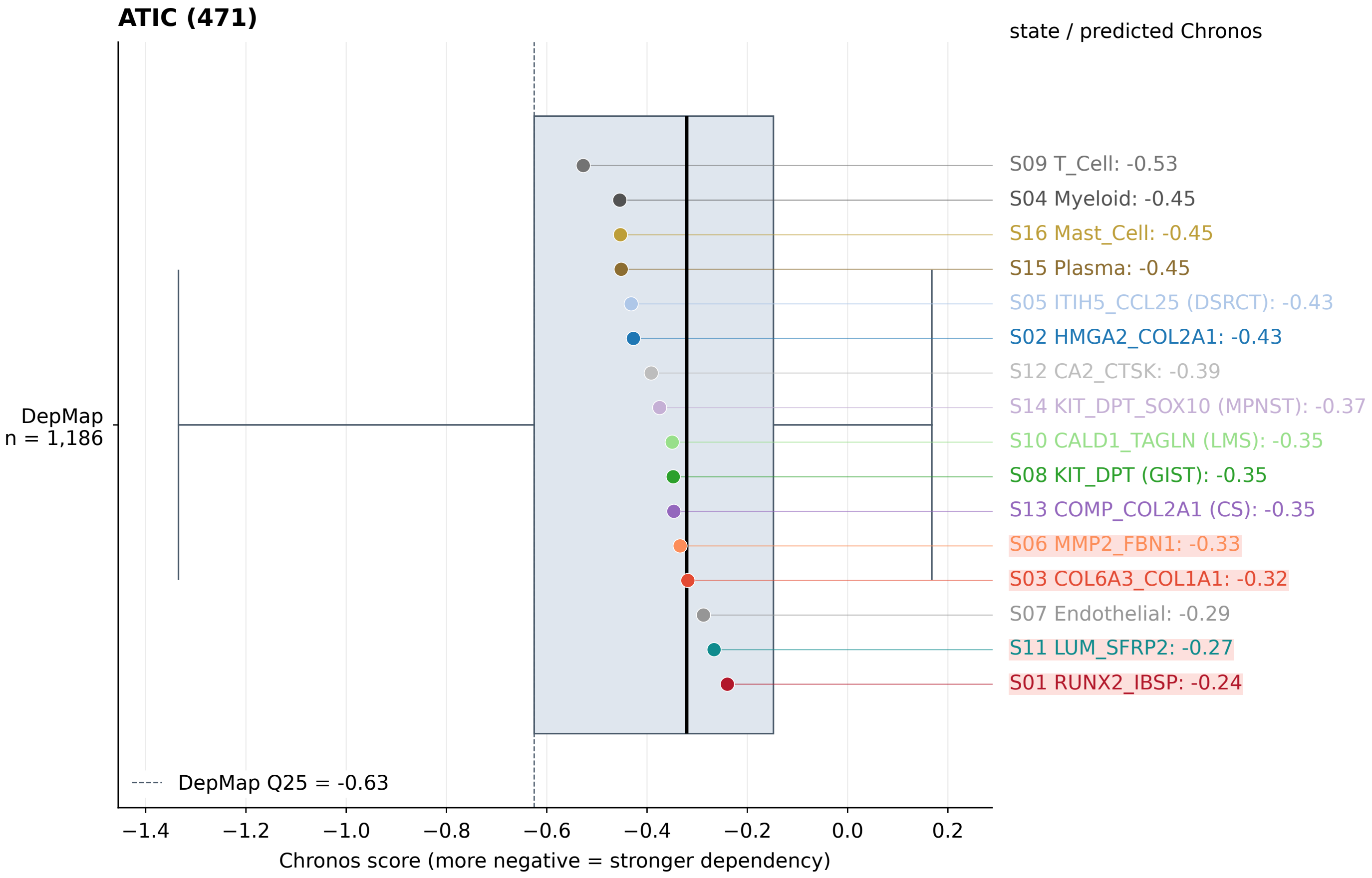

ATIC (471)
state / predicted Chronos
S09 T_Cell: -0.53
S04 Myeloid: -0.45
S16 Mast_Cell: -0.45
S15 Plasma: -0.45
S05 ITIH5_CCL25 (DSRCT): -0.43
S02 HMGA2_COL2A1: -0.43
S12 CA2_CTSK: -0.39
S14 KIT_DPT_SOX10 (MPNST): -0.37
S10 CALD1_TAGLN (LMS): -0.35
S08 KIT_DPT (GIST): -0.35
S13 COMP_COL2A1 (CS): -0.35
S06 MMP2_FBN1: -0.33
S03 COL6A3_COL1A1: -0.32
S07 Endothelial: -0.29
S11 LUM_SFRP2: -0.27
S01 RUNX2_IBSP: -0.24
DepMap
n = 1,186
DepMap Q25 = -0.63
−1.4 −1.2 −1.0 −0.8 −0.6 −0.4 −0.2 0.0 0.2
Chronos score (more negative = stronger dependency)

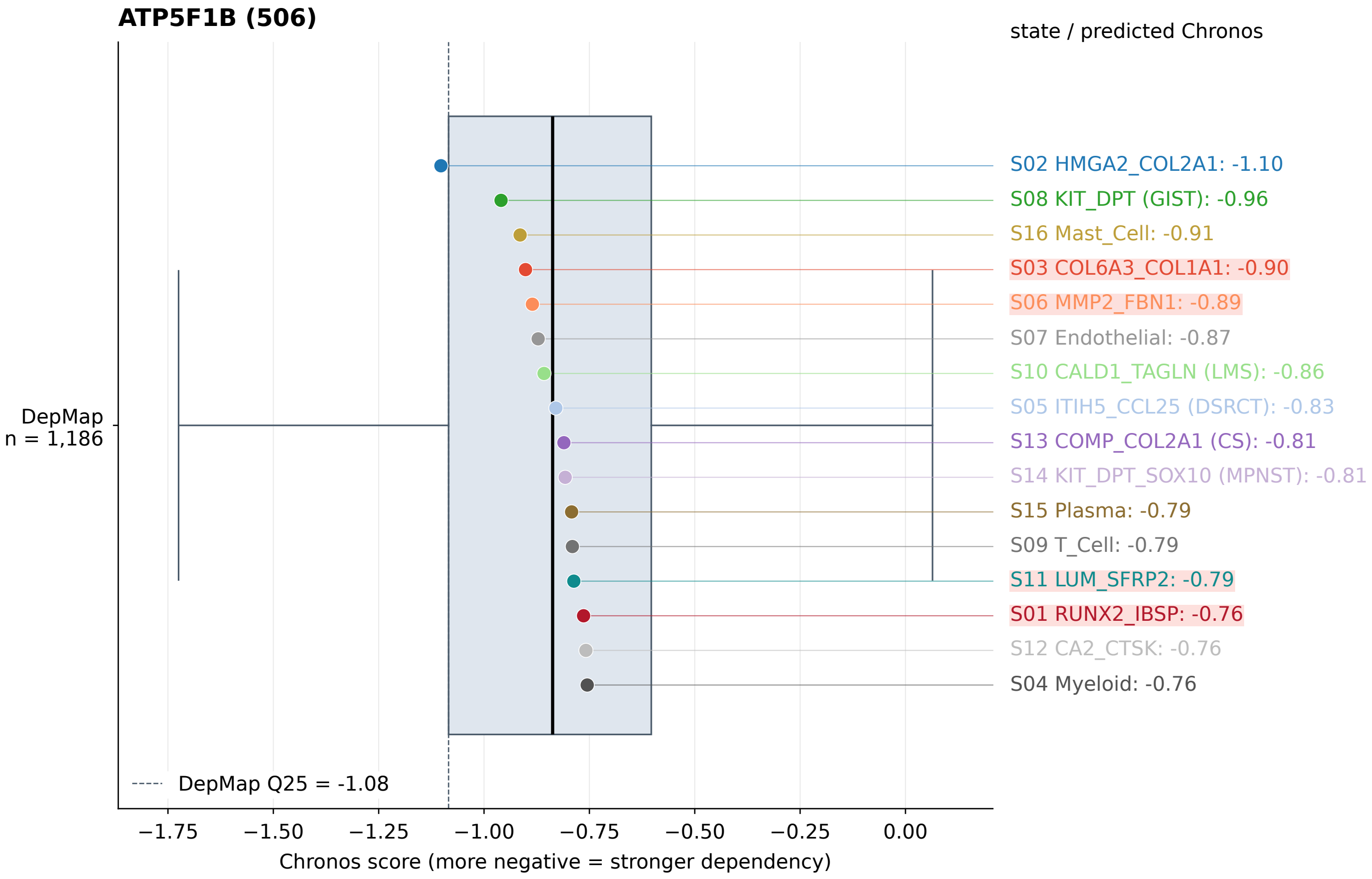

ATP5F1B (506)
state / predicted Chronos
S02 HMGA2_COL2A1: -1.10
S08 KIT_DPT (GIST): -0.96
S16 Mast_Cell: -0.91
S03 COL6A3_COL1A1: -0.90
S06 MMP2_FBN1: -0.89
S07 Endothelial: -0.87
S10 CALD1_TAGLN (LMS): -0.86
S05 ITIH5_CCL25 (DSRCT): -0.83
S13 COMP_COL2A1 (CS): -0.81
S14 KIT_DPT_SOX10 (MPNST): -0.81
S15 Plasma: -0.79
S09 T_Cell: -0.79
S11 LUM_SFRP2: -0.79
S01 RUNX2_IBSP: -0.76
S12 CA2_CTSK: -0.76
S04 Myeloid: -0.76
DepMap
n = 1,186
DepMap Q25 = -1.08
−1.75 −1.50 −1.25 −1.00 −0.75 −0.50 −0.25 0.00
Chronos score (more negative = stronger dependency)

### ATP6V1G1 (9550)

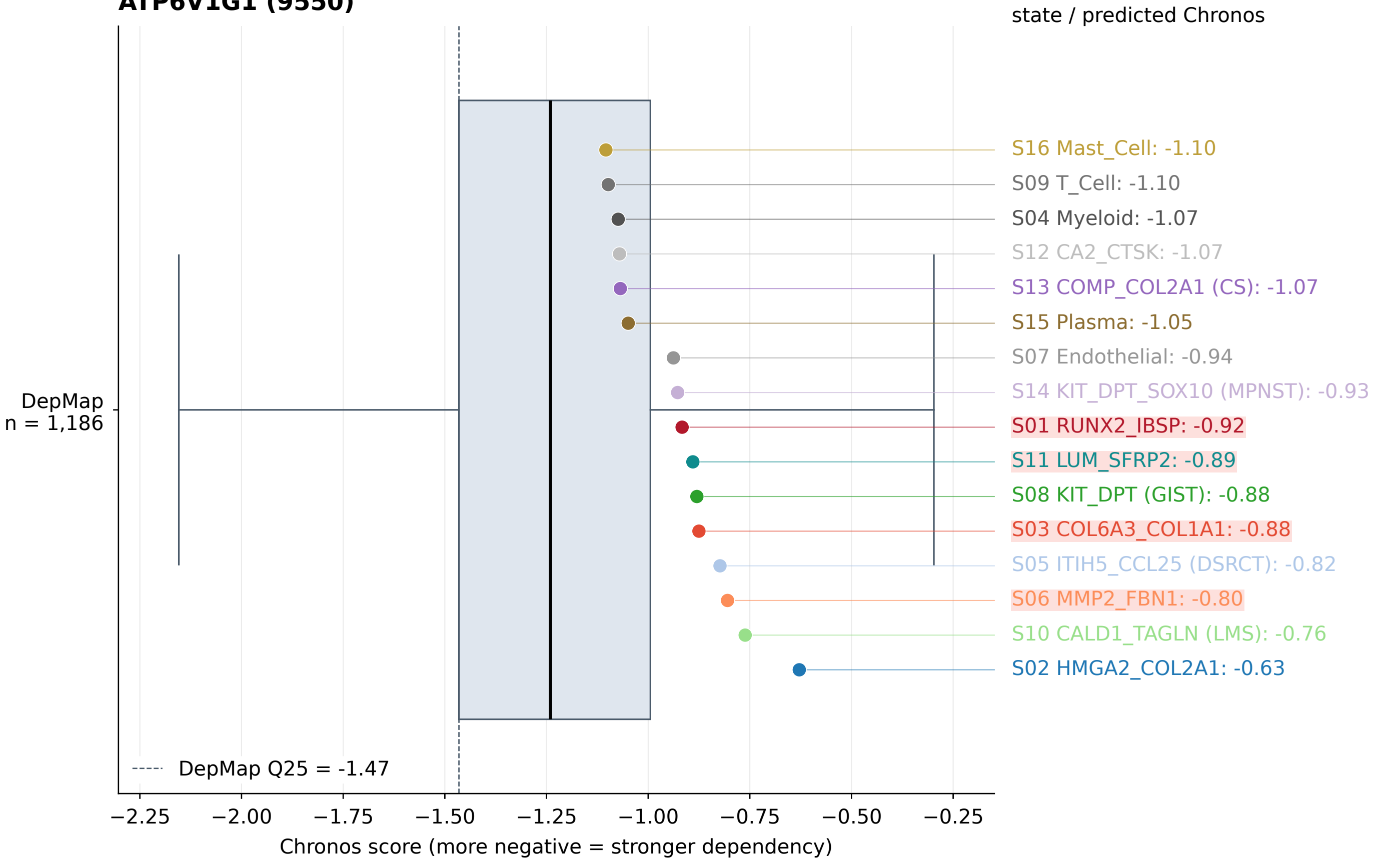

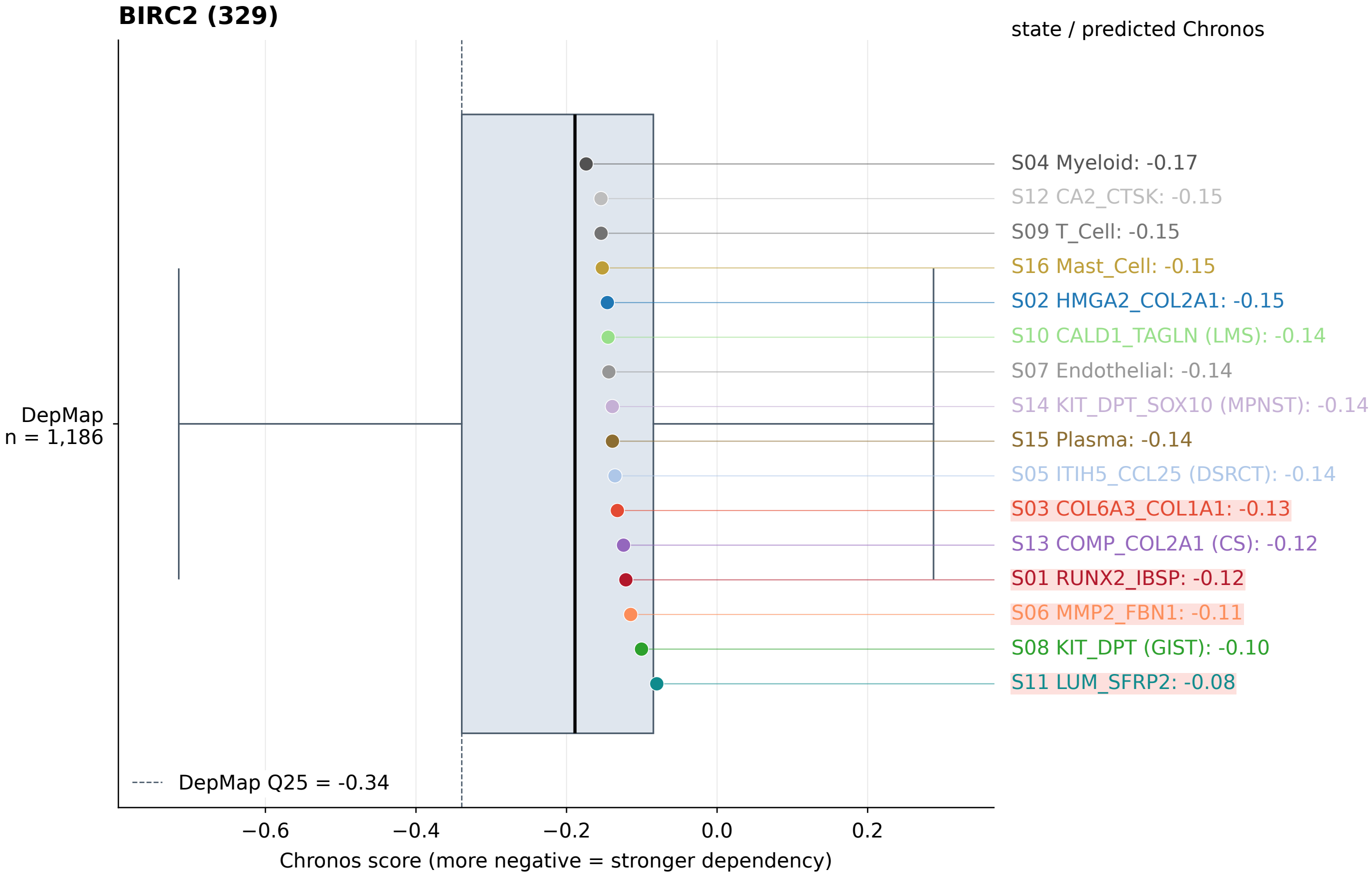

BIRC2 (329)
state / predicted Chronos
S04 Myeloid: -0.17
S12 CA2_CTSK: -0.15
S09 T_Cell: -0.15
S16 Mast_Cell: -0.15
S02 HMGA2_COL2A1: -0.15
S10 CALD1_TAGLN (LMS): -0.14
S07 Endothelial: -0.14
S14 KIT_DPT_SOX10 (MPNST): -0.14
S15 Plasma: -0.14
S05 ITIH5_CCL25 (DSRCT): -0.14
S03 COL6A3_COL1A1: -0.13
S13 COMP_COL2A1 (CS): -0.12
S01 RUNX2_IBSP: -0.12
S06 MMP2_FBN1: -0.11
S08 KIT_DPT (GIST): -0.10
S11 LUM_SFRP2: -0.08
DepMap
n = 1,186
DepMap Q25 = -0.34
−0.6
−0.4
−0.2
0.0
0.2
Chronos score (more negative = stronger dependency)

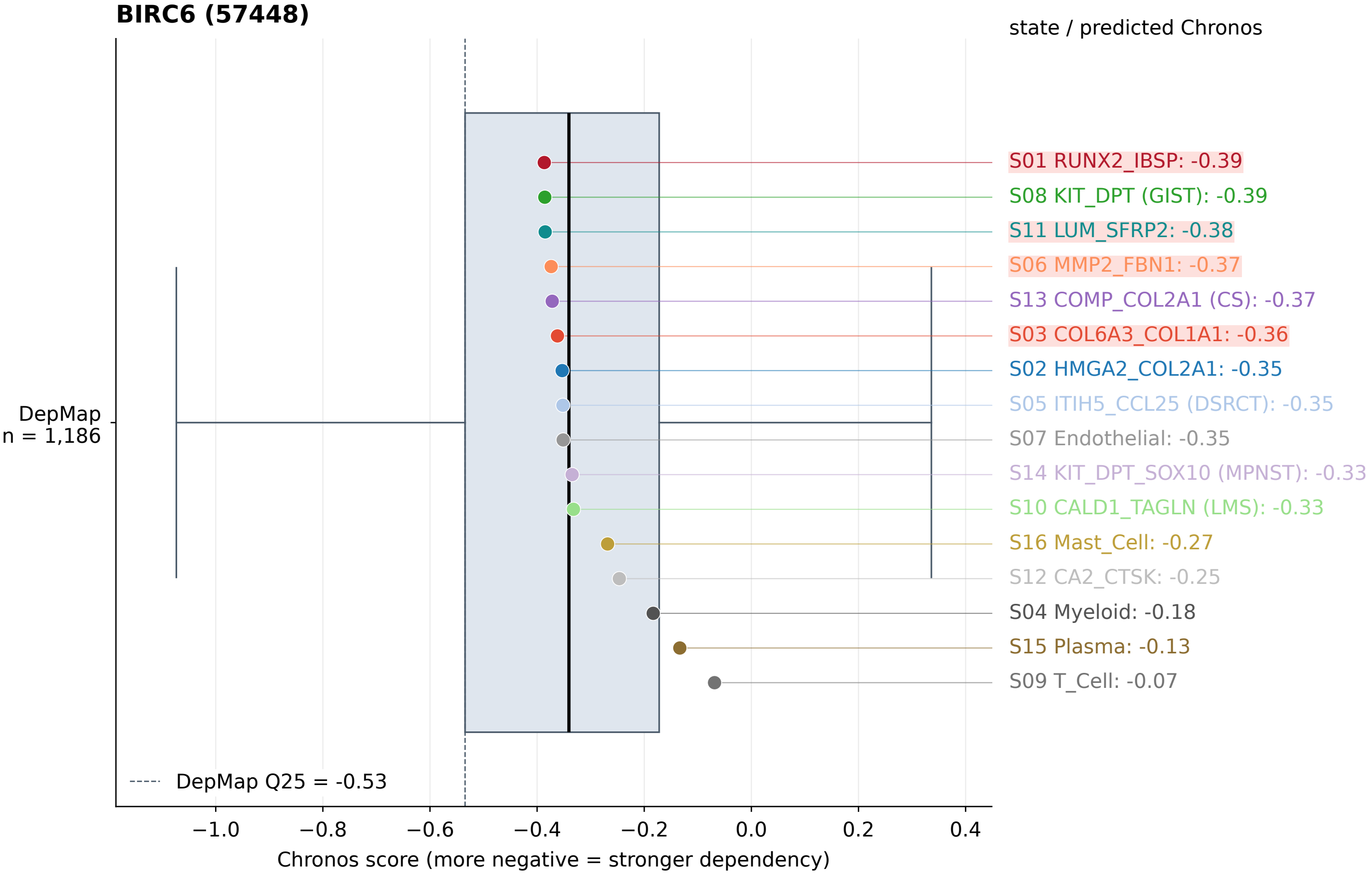

BIRC6 (57448)
state / predicted Chronos
S01 RUNX2_IBSP: -0.39
S08 KIT_DPT (GIST): -0.39
S11 LUM_SFRP2: -0.38
S06 MMP2_FBN1: -0.37
S13 COMP_COL2A1 (CS): -0.37
S03 COL6A3_COL1A1: -0.36
S02 HMGA2_COL2A1: -0.35
S05 ITIH5_CCL25 (DSRCT): -0.35
S07 Endothelial: -0.35
S14 KIT_DPT_SOX10 (MPNST): -0.33
S10 CALD1_TAGLN (LMS): -0.33
S16 Mast_Cell: -0.27
S12 CA2_CTSK: -0.25
S04 Myeloid: -0.18
S15 Plasma: -0.13
S09 T_Cell: -0.07
DepMap
n = 1,186
DepMap Q25 = -0.53
−1.0 −0.8 −0.6 −0.4 −0.2 0.0 0.2 0.4
Chronos score (more negative = stronger dependency)

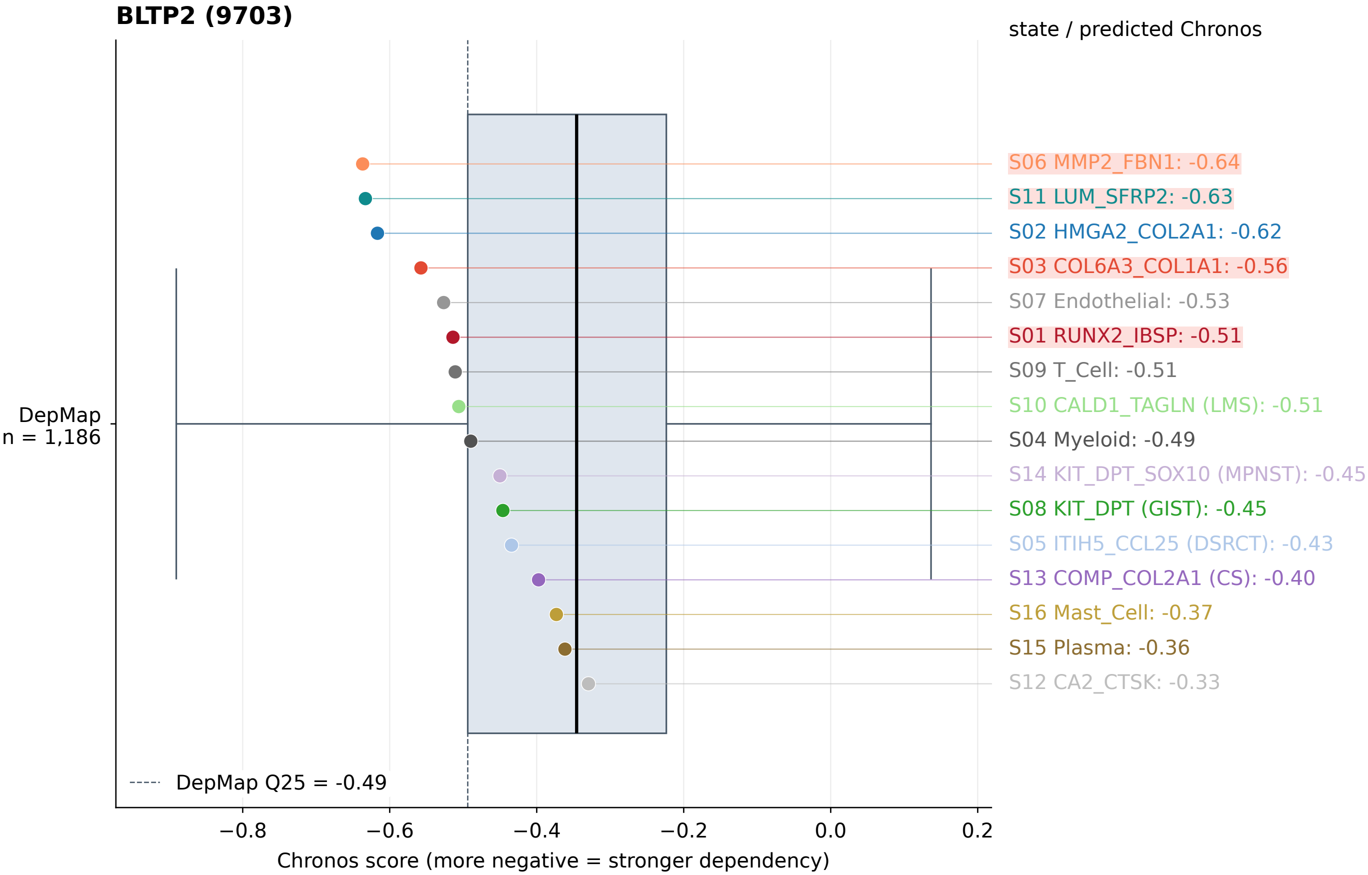

BLTP2 (9703)
state / predicted Chronos
S06 MMP2_FBN1: -0.64
S11 LUM_SFRP2: -0.63
S02 HMGA2_COL2A1: -0.62
S03 COL6A3_COL1A1: -0.56
S07 Endothelial: -0.53
S01 RUNX2_IBSP: -0.51
S09 T_Cell: -0.51
S10 CALD1_TAGLN (LMS): -0.51
S04 Myeloid: -0.49
S14 KIT_DPT_SOX10 (MPNST): -0.45
S08 KIT_DPT (GIST): -0.45
S05 ITIH5_CCL25 (DSRCT): -0.43
S13 COMP_COL2A1 (CS): -0.40
S16 Mast_Cell: -0.37
S15 Plasma: -0.36
S12 CA2_CTSK: -0.33
DepMap
n = 1,186
DepMap Q25 = -0.49
−0.8 −0.6 −0.4 −0.2 0.0 0.2
Chronos score (more negative = stronger dependency)

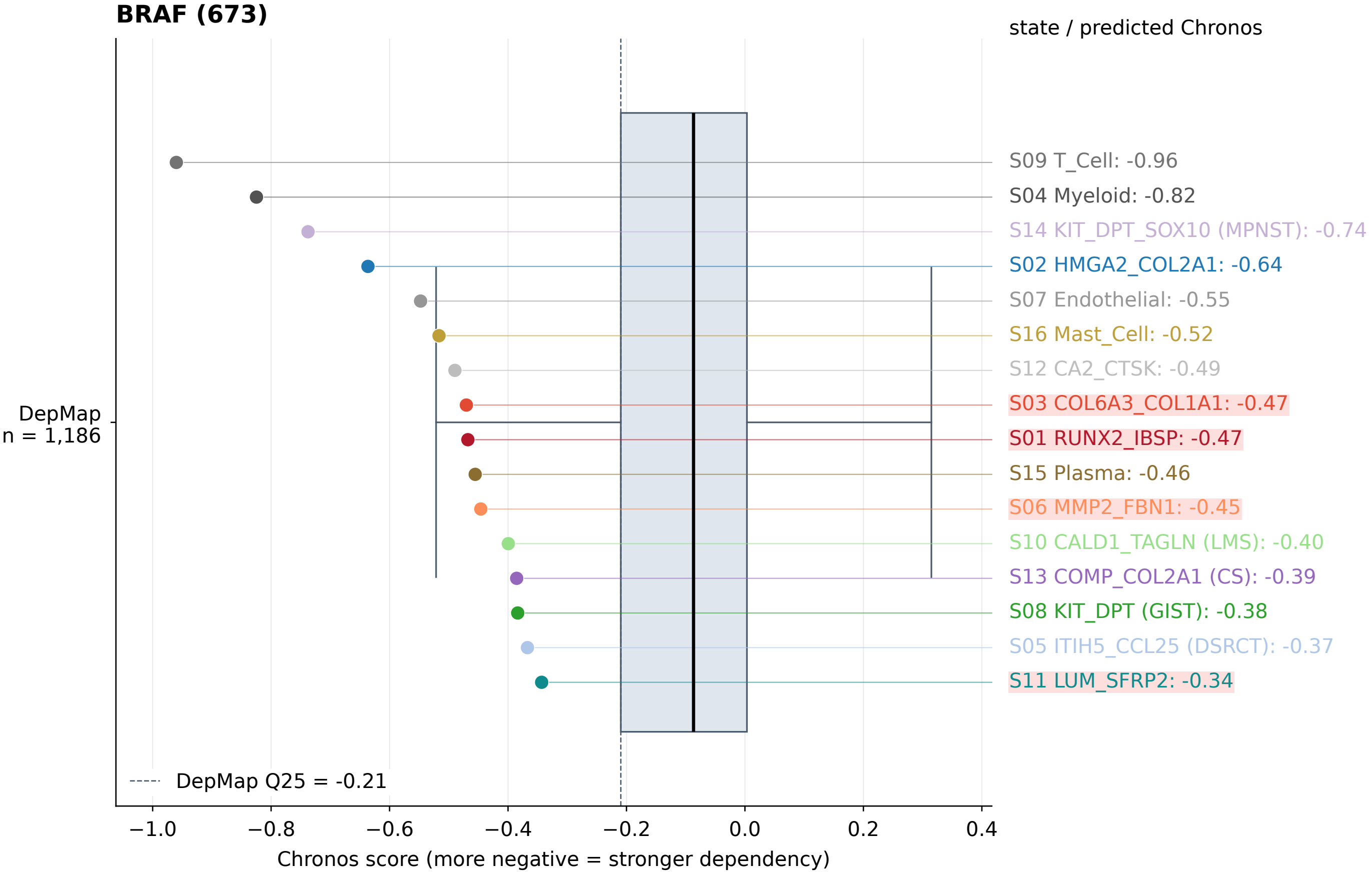

BRAF (673)
state / predicted Chronos
S09 T_Cell: -0.96
S04 Myeloid: -0.82
S14 KIT_DPT_SOX10 (MPNST): -0.74
S02 HMGA2_COL2A1: -0.64
S07 Endothelial: -0.55
S16 Mast_Cell: -0.52
S12 CA2_CTSK: -0.49
S03 COL6A3_COL1A1: -0.47
S01 RUNX2_IBSP: -0.47
S15 Plasma: -0.46
S06 MMP2_FBN1: -0.45
S10 CALD1_TAGLN (LMS): -0.40
S13 COMP_COL2A1 (CS): -0.39
S08 KIT_DPT (GIST): -0.38
S05 ITIH5_CCL25 (DSRCT): -0.37
S11 LUM_SFRP2: -0.34
DepMap
n = 1,186
DepMap Q25 = -0.21
−1.0
−0.8
−0.6
−0.4
−0.2
0.0
0.2
0.4
Chronos score (more negative = stronger dependency)

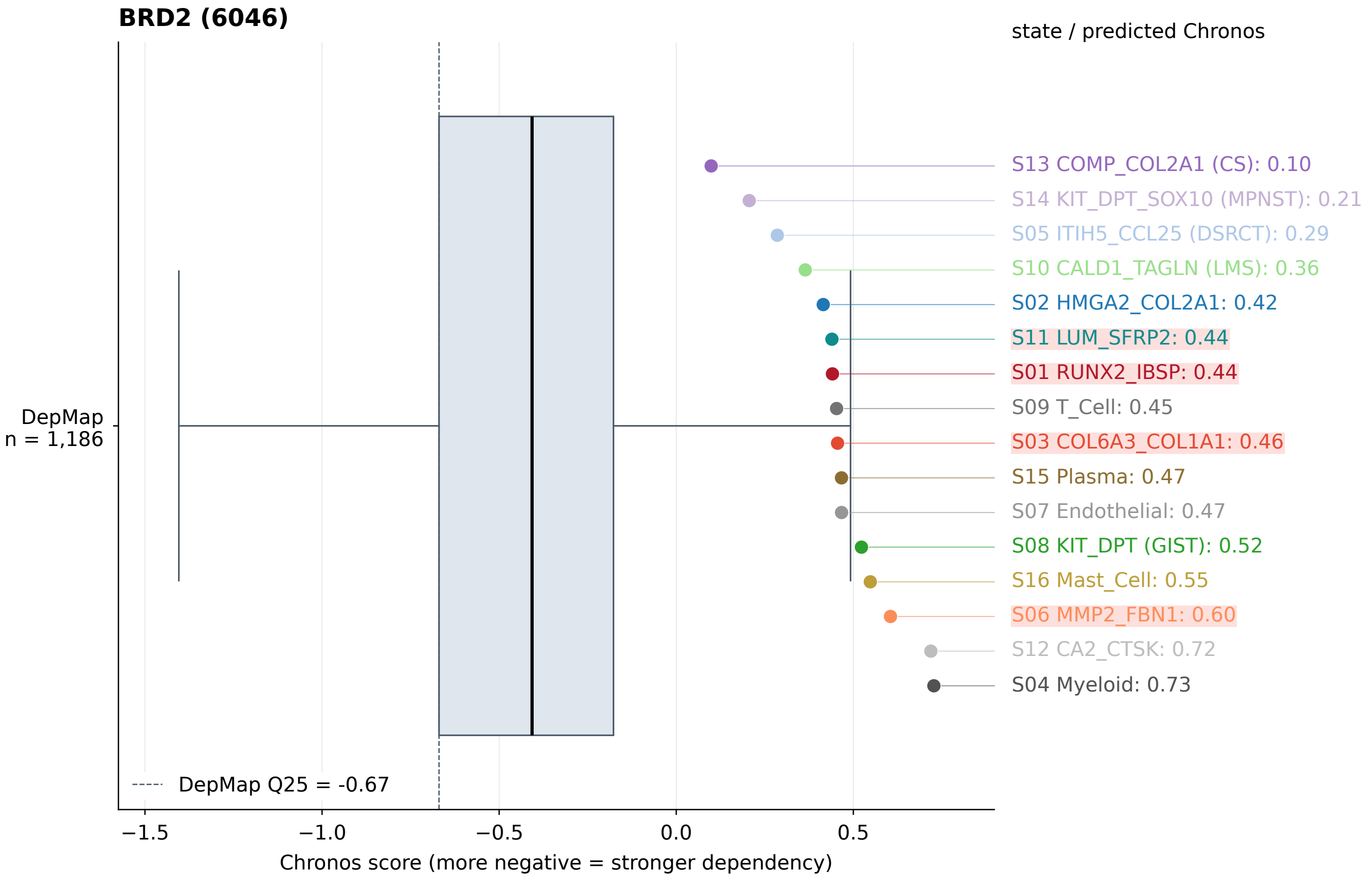

BRD2 (6046)
state / predicted Chronos
S13 COMP_COL2A1 (CS): 0.10
S14 KIT_DPT_SOX10 (MPNST): 0.21
S05 ITIH5_CCL25 (DSRCT): 0.29
S10 CALD1_TAGLN (LMS): 0.36
S02 HMGA2_COL2A1: 0.42
S11 LUM_SFRP2: 0.44
S01 RUNX2_IBSP: 0.44
S09 T_Cell: 0.45
S03 COL6A3_COL1A1: 0.46
S15 Plasma: 0.47
S07 Endothelial: 0.47
S08 KIT_DPT (GIST): 0.52
S16 Mast_Cell: 0.55
S06 MMP2_FBN1: 0.60
S12 CA2_CTSK: 0.72
S04 Myeloid: 0.73
DepMap
n = 1,186
DepMap Q25 = -0.67
−1.5
−1.0
−0.5
0.0
0.5
Chronos score (more negative = stronger dependency)

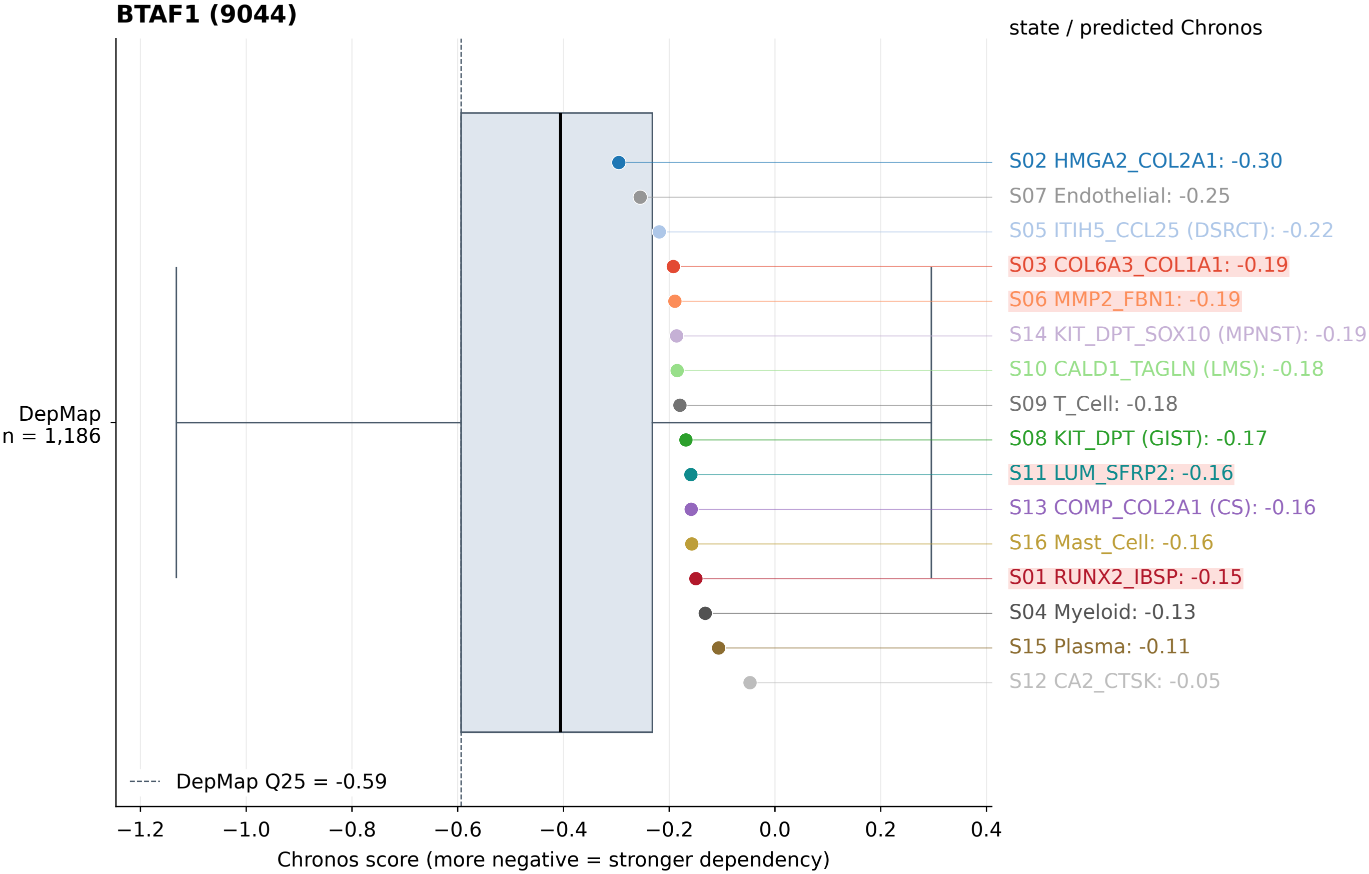

BTAF1 (9044)
state / predicted Chronos
S02 HMGA2_COL2A1: -0.30
S07 Endothelial: -0.25
S05 ITIH5_CCL25 (DSRCT): -0.22
S03 COL6A3_COL1A1: -0.19
S06 MMP2_FBN1: -0.19
S14 KIT_DPT_SOX10 (MPNST): -0.19
S10 CALD1_TAGLN (LMS): -0.18
S09 T_Cell: -0.18
S08 KIT_DPT (GIST): -0.17
S11 LUM_SFRP2: -0.16
S13 COMP_COL2A1 (CS): -0.16
S16 Mast_Cell: -0.16
S01 RUNX2_IBSP: -0.15
S04 Myeloid: -0.13
S15 Plasma: -0.11
S12 CA2_CTSK: -0.05
DepMap
n = 1,186
DepMap Q25 = -0.59
−1.2 −1.0 −0.8 −0.6 −0.4 −0.2 0.0 0.2 0.4
Chronos score (more negative = stronger dependency)

### C19orf25 (148223)

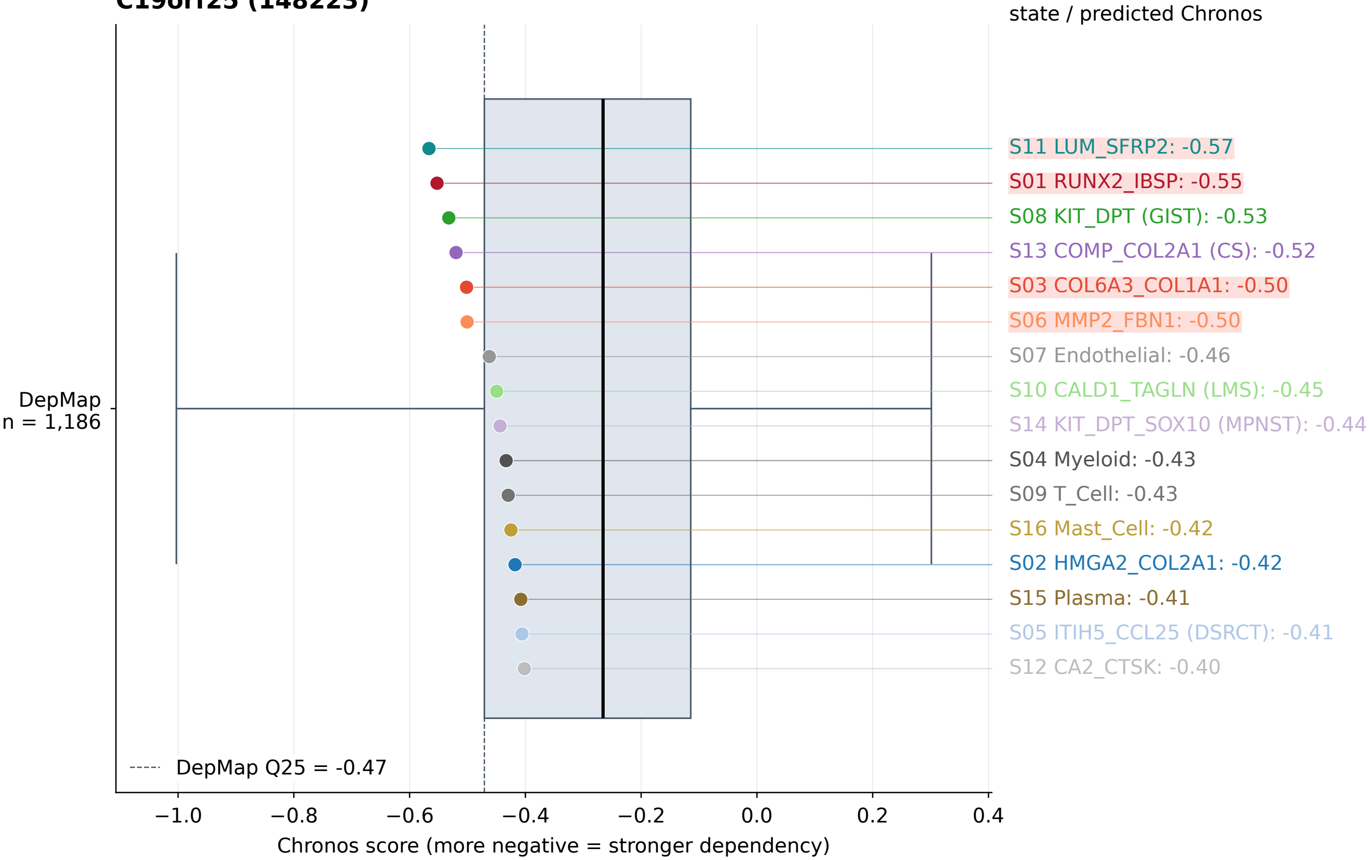

### CAB39 (51719)

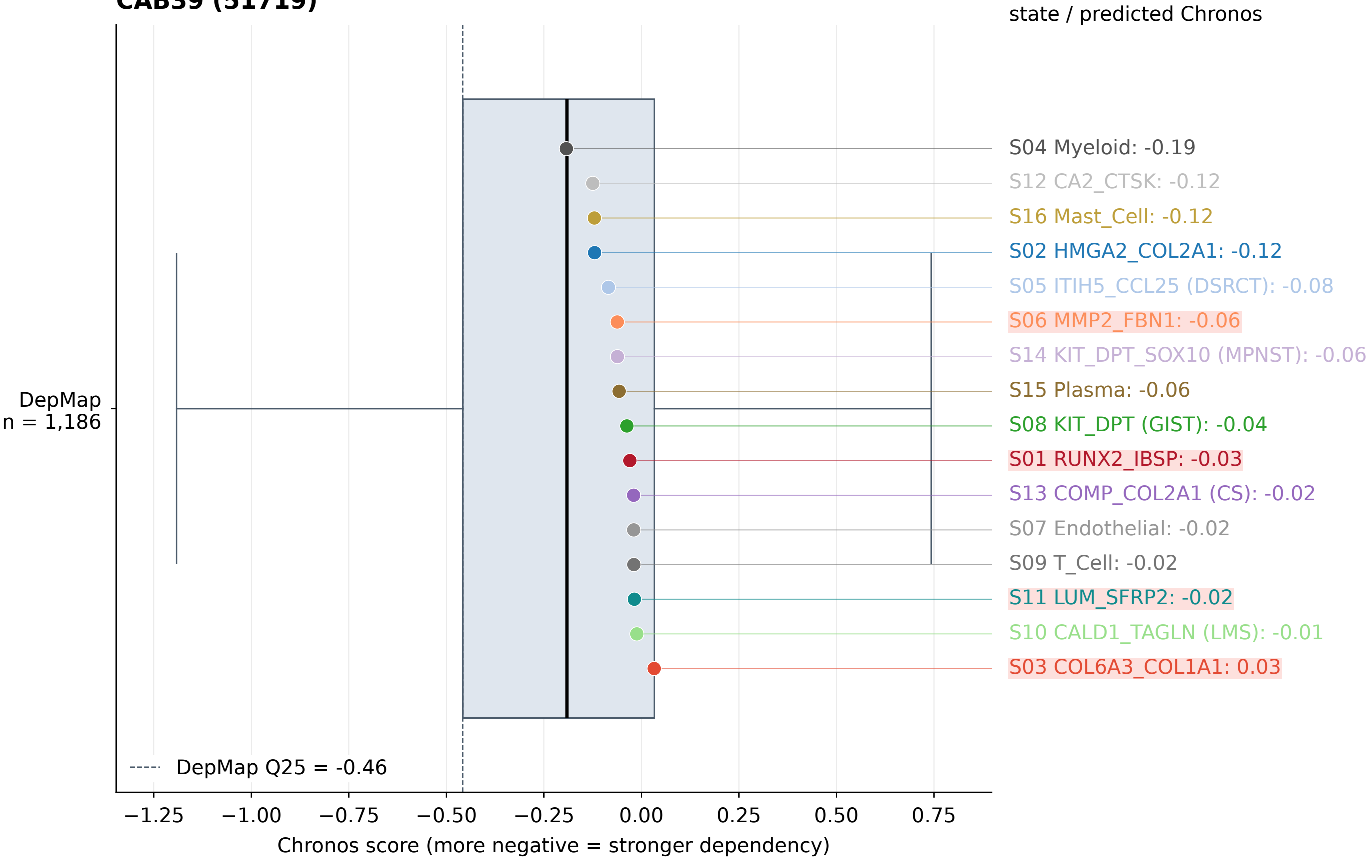


state / predicted Chronos
S04 Myeloid: -0.19
S12 CA2_CTSK: -0.12
S16 Mast_Cell: -0.12
S02 HMGA2_COL2A1: -0.12
S05 ITIH5_CCL25 (DSRCT): -0.08
S06 MMP2_FBN1: -0.06
S14 KIT_DPT_SOX10 (MPNST): -0.06
S15 Plasma: -0.06
S08 KIT_DPT (GIST): -0.04
S01 RUNX2_IBSP: -0.03
S13 COMP_COL2A1 (CS): -0.02
S07 Endothelial: -0.02
S09 T_Cell: -0.02
S11 LUM_SFRP2: -0.02
S10 CALD1_TAGLN (LMS): -0.01
S03 COL6A3_COL1A1: 0.03
DepMap
n = 1,186
DepMap Q25 = -0.46
−1.25 −1.00 −0.75 −0.50 −0.25 0.00 0.25 0.50 0.75
Chronos score (more negative = stronger dependency)

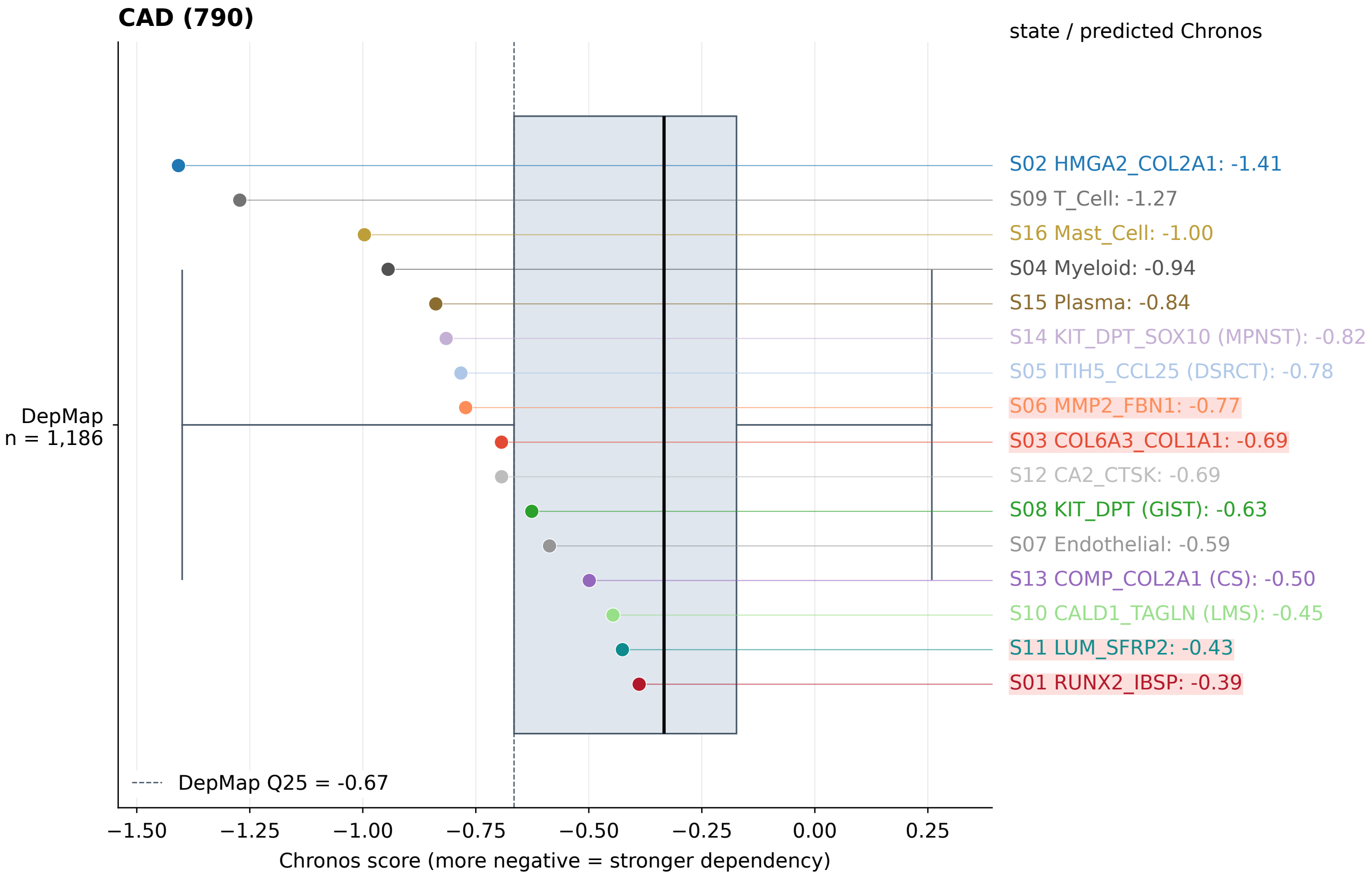

CAD (790)
state / predicted Chronos
S02 HMGA2_COL2A1: -1.41
S09 T_Cell: -1.27
S16 Mast_Cell: -1.00
S04 Myeloid: -0.94
S15 Plasma: -0.84
S14 KIT_DPT_SOX10 (MPNST): -0.82
S05 ITIH5_CCL25 (DSRCT): -0.78
S06 MMP2_FBN1: -0.77
S03 COL6A3_COL1A1: -0.69
S12 CA2_CTSK: -0.69
S08 KIT_DPT (GIST): -0.63
S07 Endothelial: -0.59
S13 COMP_COL2A1 (CS): -0.50
S10 CALD1_TAGLN (LMS): -0.45
S11 LUM_SFRP2: -0.43
S01 RUNX2_IBSP: -0.39
DepMap
n = 1,186
DepMap Q25 = -0.67
−1.50
−1.25
−1.00
−0.75
−0.50
−0.25
0.00
0.25
Chronos score (more negative = stronger dependency)

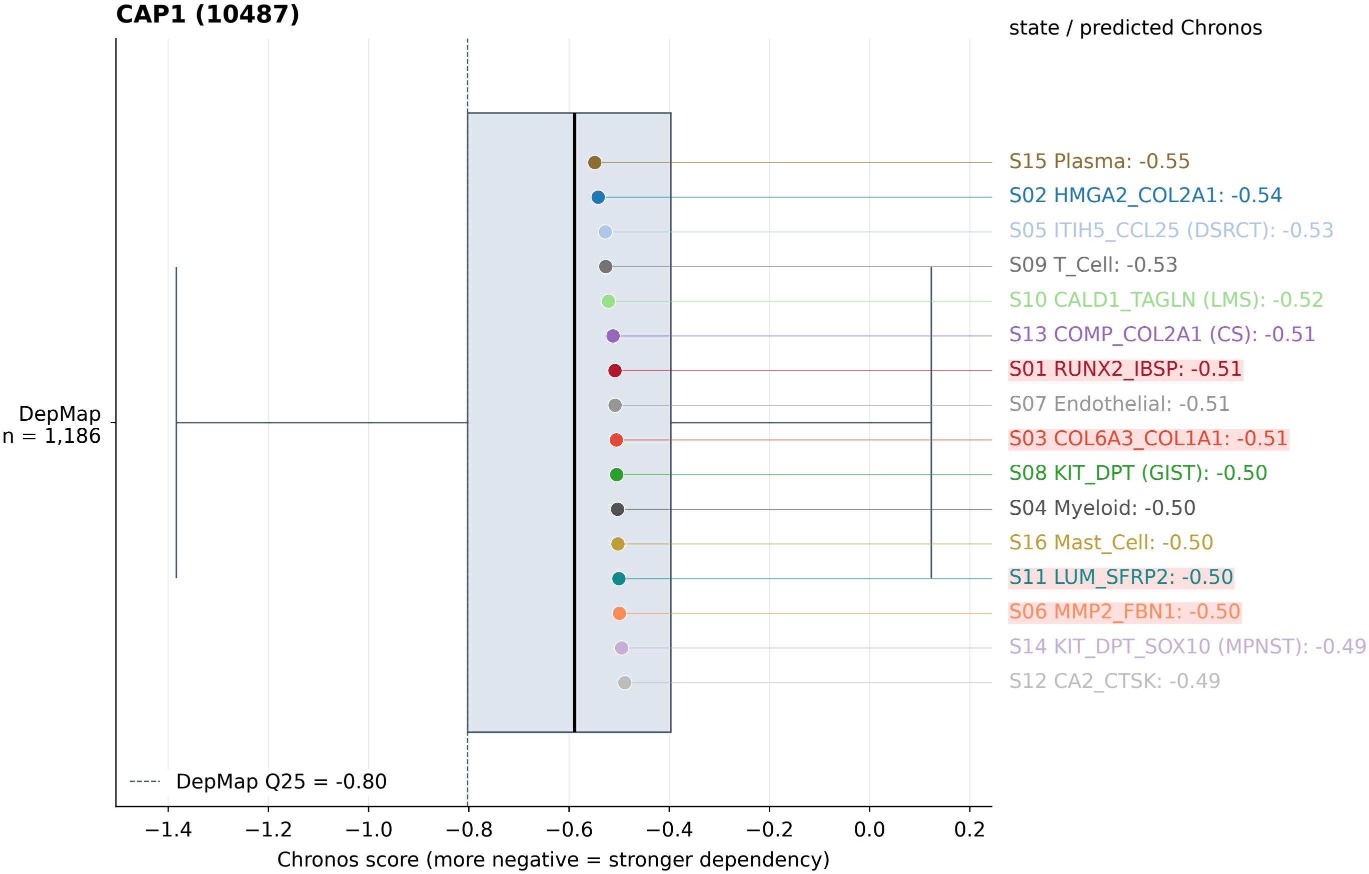

CAP1 (10487)
state / predicted Chronos
S15 Plasma: -0.55
S02 HMGA2_COL2A1: -0.54
S05 ITIH5_CCL25 (DSRCT): -0.53
S09 T_Cell: -0.53
S10 CALD1_TAGLN (LMS): -0.52
S13 COMP_COL2A1 (CS): -0.51
S01 RUNX2_IBSP: -0.51
S07 Endothelial: -0.51
S03 COL6A3_COL1A1: -0.51
S08 KIT_DPT (GIST): -0.50
S04 Myeloid: -0.50
S16 Mast_Cell: -0.50
S11 LUM_SFRP2: -0.50
S06 MMP2_FBN1: -0.50
S14 KIT_DPT_SOX10 (MPNST): -0.49
S12 CA2_CTSK: -0.49
DepMap
n = 1,186
DepMap Q25 = -0.80
−1.4 −1.2 −1.0 −0.8 −0.6 −0.4 −0.2 0.0 0.2
Chronos score (more negative = stronger dependency)

### CAPZB (832)

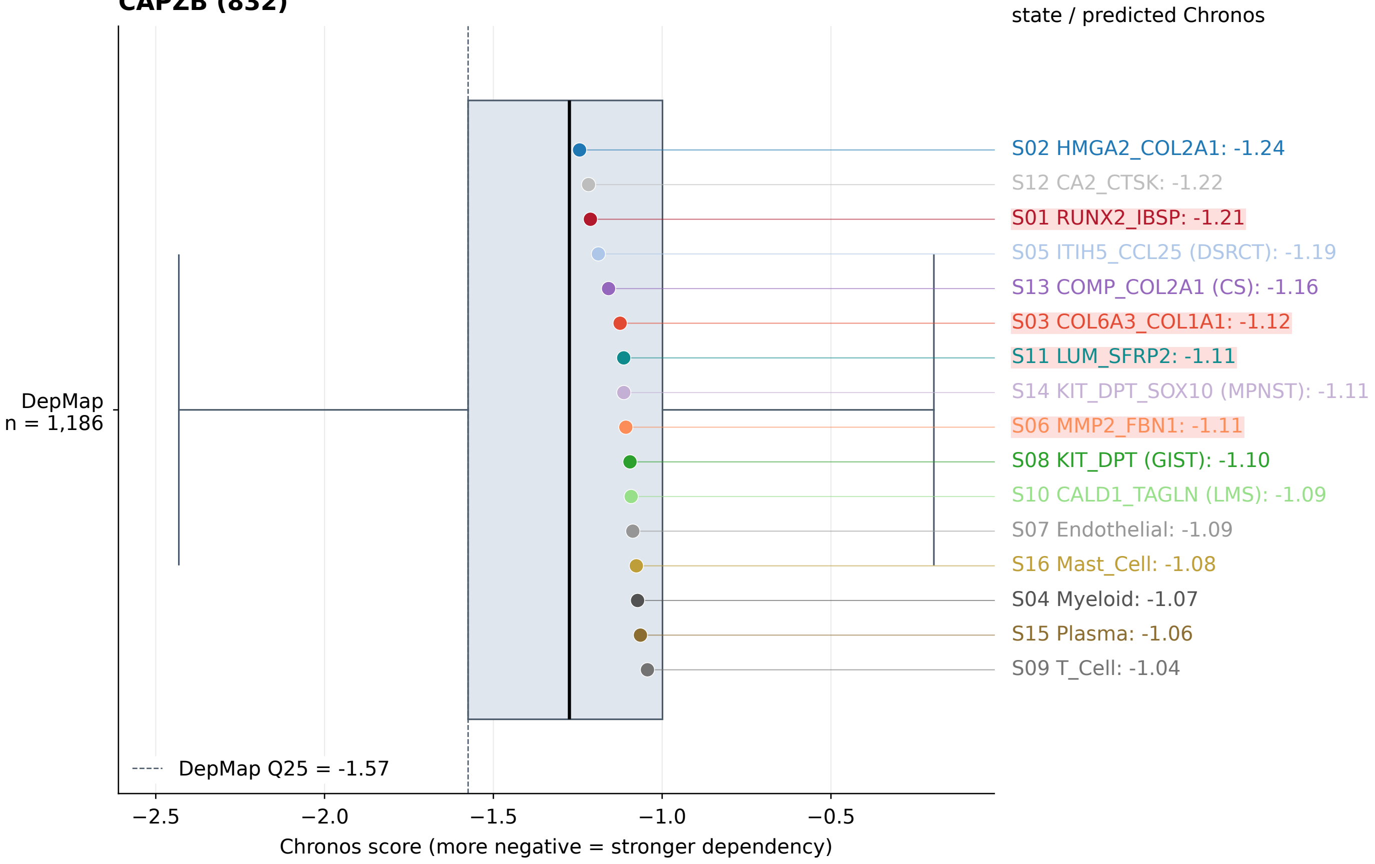


state / predicted Chronos
S02 HMGA2_COL2A1: -1.24
S12 CA2_CTSK: -1.22
S01 RUNX2_IBSP: -1.21
S05 ITIH5_CCL25 (DSRCT): -1.19
S13 COMP_COL2A1 (CS): -1.16
S03 COL6A3_COL1A1: -1.12
S11 LUM_SFRP2: -1.11
S14 KIT_DPT_SOX10 (MPNST): -1.11
S06 MMP2_FBN1: -1.11
S08 KIT_DPT (GIST): -1.10
S10 CALD1_TAGLN (LMS): -1.09
S07 Endothelial: -1.09
S16 Mast_Cell: -1.08
S04 Myeloid: -1.07
S15 Plasma: -1.06
S09 T_Cell: -1.04
DepMap
n = 1,186
DepMap Q25 = -1.57
−2.5
−2.0
−1.5
−1.0
−0.5
Chronos score (more negative = stronger dependency)

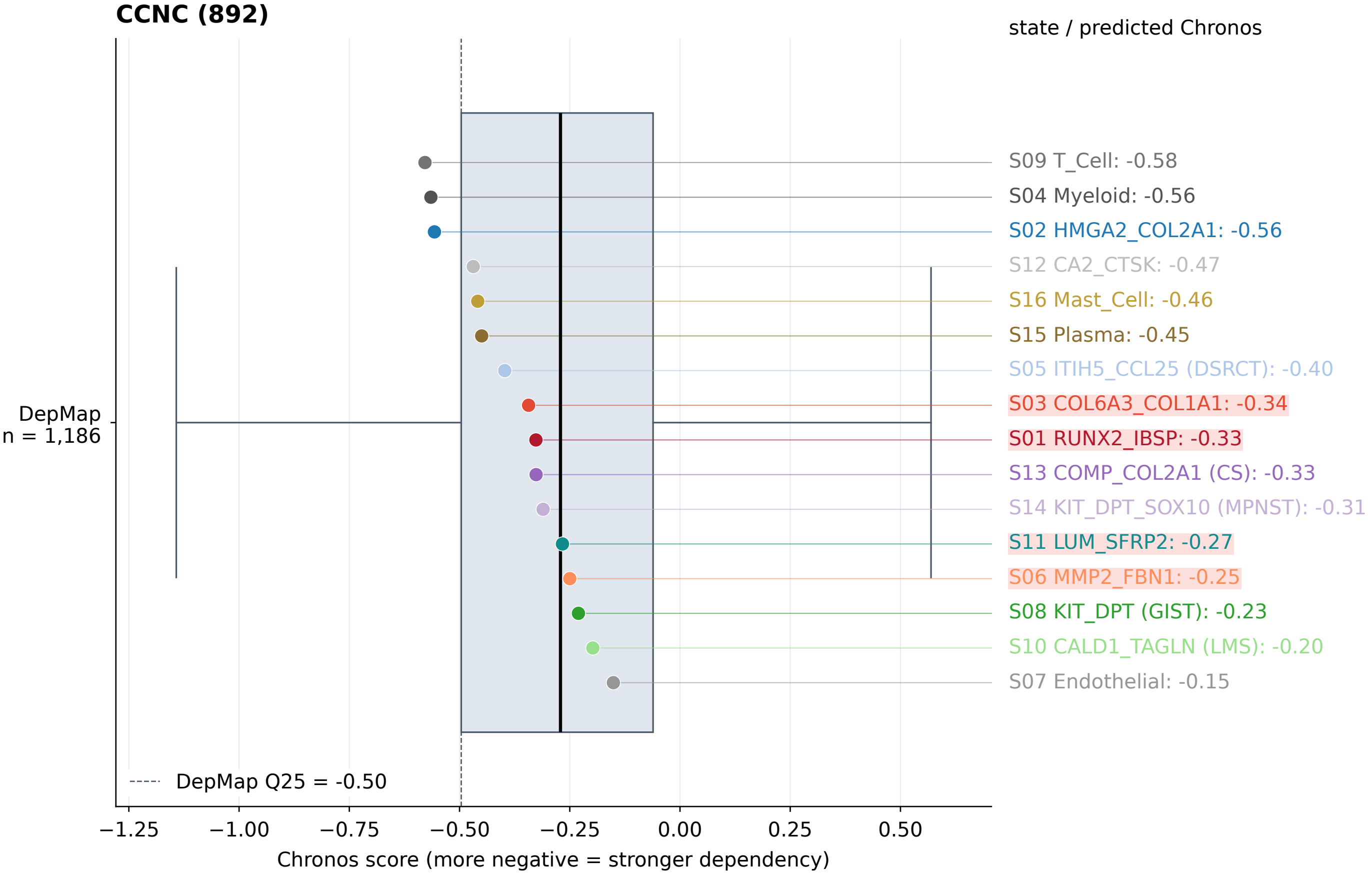

CCNC (892)
state / predicted Chronos
S09 T_Cell: -0.58
S04 Myeloid: -0.56
S02 HMGA2_COL2A1: -0.56
S12 CA2_CTSK: -0.47
S16 Mast_Cell: -0.46
S15 Plasma: -0.45
S05 ITIH5_CCL25 (DSRCT): -0.40
S03 COL6A3_COL1A1: -0.34
S01 RUNX2_IBSP: -0.33
S13 COMP_COL2A1 (CS): -0.33
S14 KIT_DPT_SOX10 (MPNST): -0.31
S11 LUM_SFRP2: -0.27
S06 MMP2_FBN1: -0.25
S08 KIT_DPT (GIST): -0.23
S10 CALD1_TAGLN (LMS): -0.20
S07 Endothelial: -0.15
DepMap
n = 1,186
DepMap Q25 = -0.50
−1.25 −1.00 −0.75 −0.50 −0.25 0.00 0.25 0.50
Chronos score (more negative = stronger dependency)

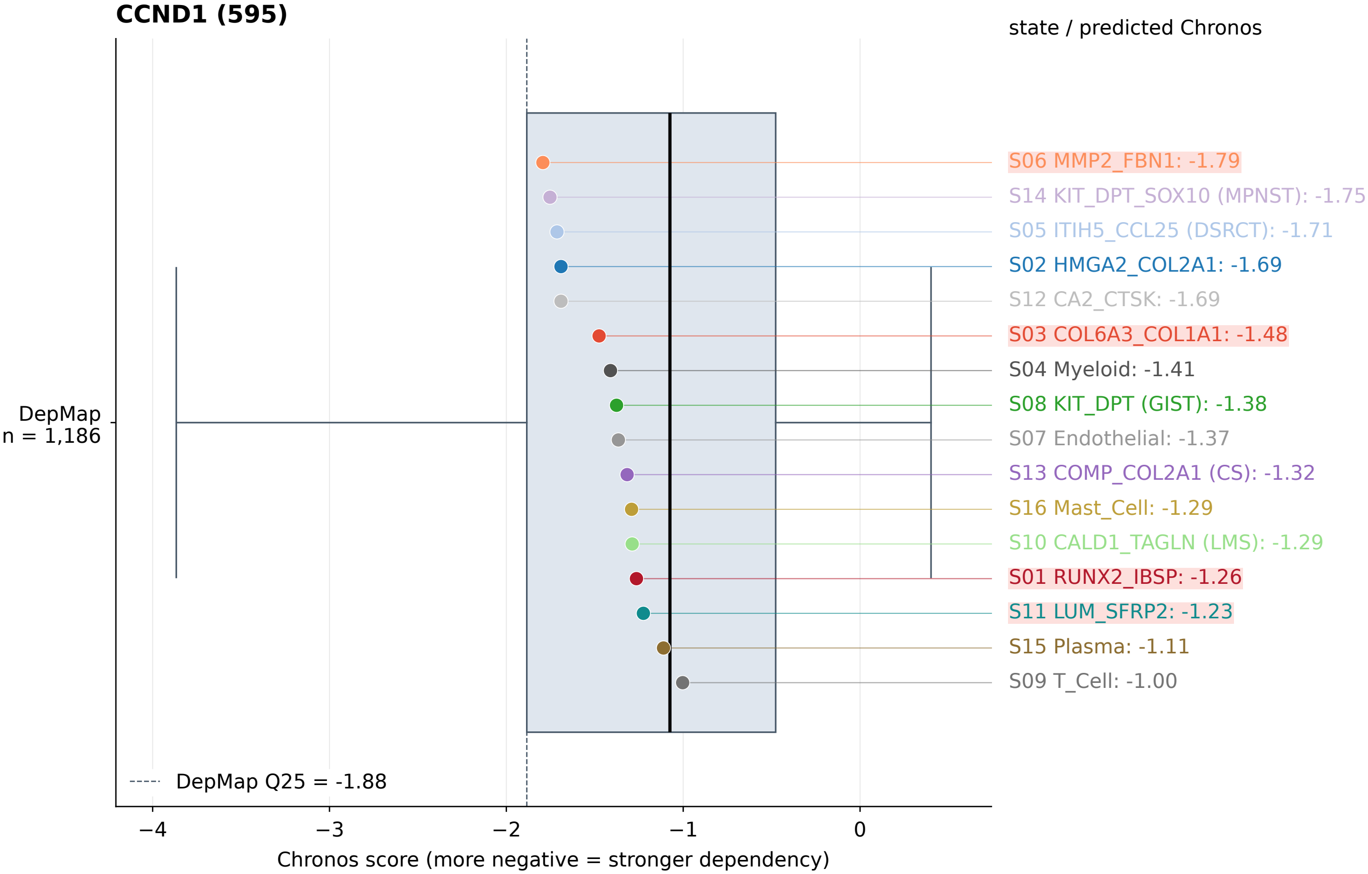

CCND1 (595)
state / predicted Chronos
S06 MMP2_FBN1: -1.79
S14 KIT_DPT_SOX10 (MPNST): -1.75
S05 ITIH5_CCL25 (DSRCT): -1.71
S02 HMGA2_COL2A1: -1.69
S12 CA2_CTSK: -1.69
S03 COL6A3_COL1A1: -1.48
S04 Myeloid: -1.41
S08 KIT_DPT (GIST): -1.38
S07 Endothelial: -1.37
S13 COMP_COL2A1 (CS): -1.32
S16 Mast_Cell: -1.29
S10 CALD1_TAGLN (LMS): -1.29
S01 RUNX2_IBSP: -1.26
S11 LUM_SFRP2: -1.23
S15 Plasma: -1.11
S09 T_Cell: -1.00
DepMap
n = 1,186
DepMap Q25 = -1.88
−4
−3
−2
−1
0
Chronos score (more negative = stronger dependency)

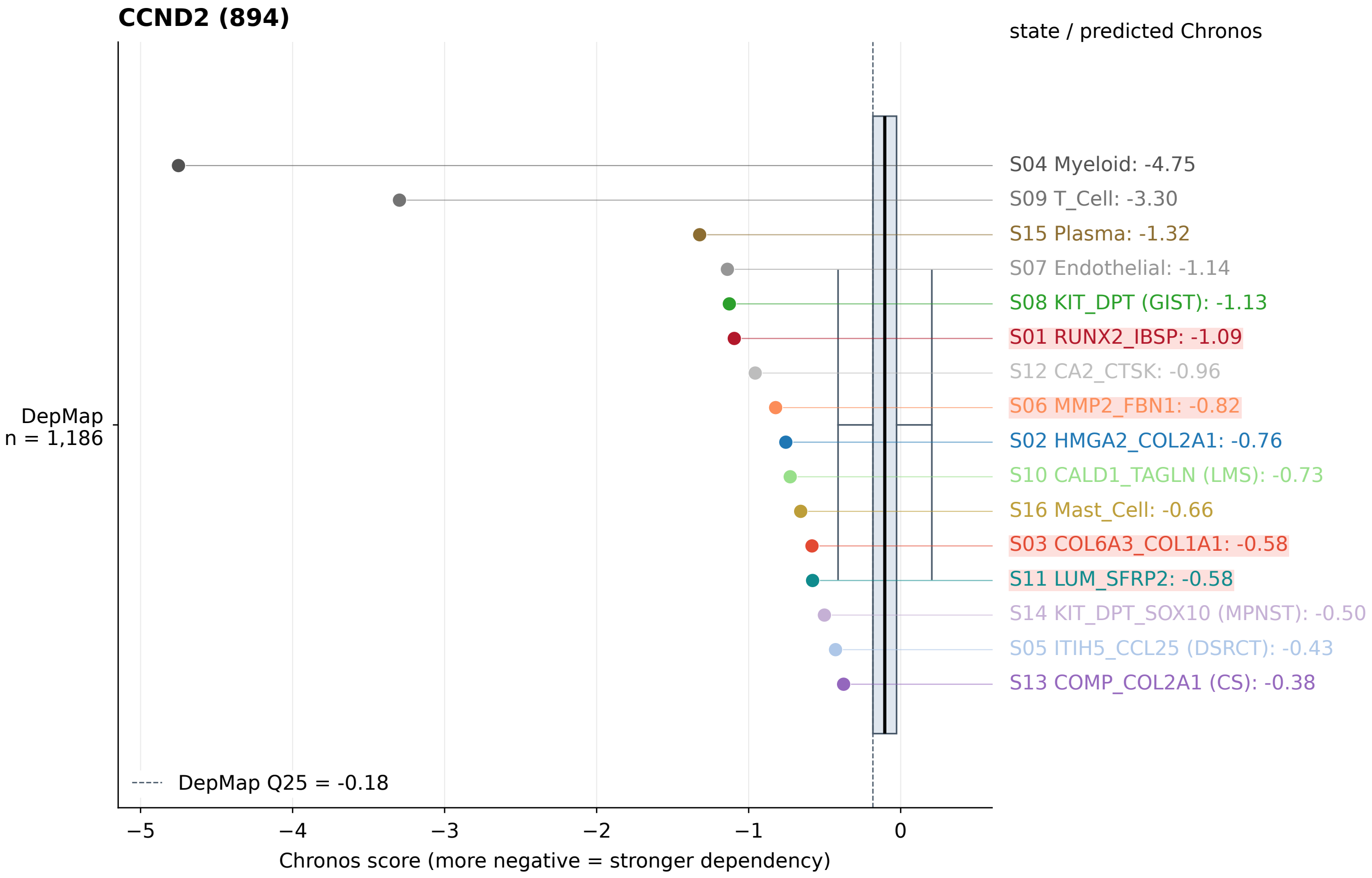

CCND2 (894)
state / predicted Chronos
S04 Myeloid: -4.75
S09 T_Cell: -3.30
S15 Plasma: -1.32
S07 Endothelial: -1.14
S08 KIT_DPT (GIST): -1.13
S01 RUNX2_IBSP: -1.09
S12 CA2_CTSK: -0.96
S06 MMP2_FBN1: -0.82
S02 HMGA2_COL2A1: -0.76
S10 CALD1_TAGLN (LMS): -0.73
S16 Mast_Cell: -0.66
S03 COL6A3_COL1A1: -0.58
S11 LUM_SFRP2: -0.58
S14 KIT_DPT_SOX10 (MPNST): -0.50
S05 ITIH5_CCL25 (DSRCT): -0.43
S13 COMP_COL2A1 (CS): -0.38
DepMap
n = 1,186
DepMap Q25 = -0.18
−5 −4 −3 −2 −1 0
Chronos score (more negative = stronger dependency)

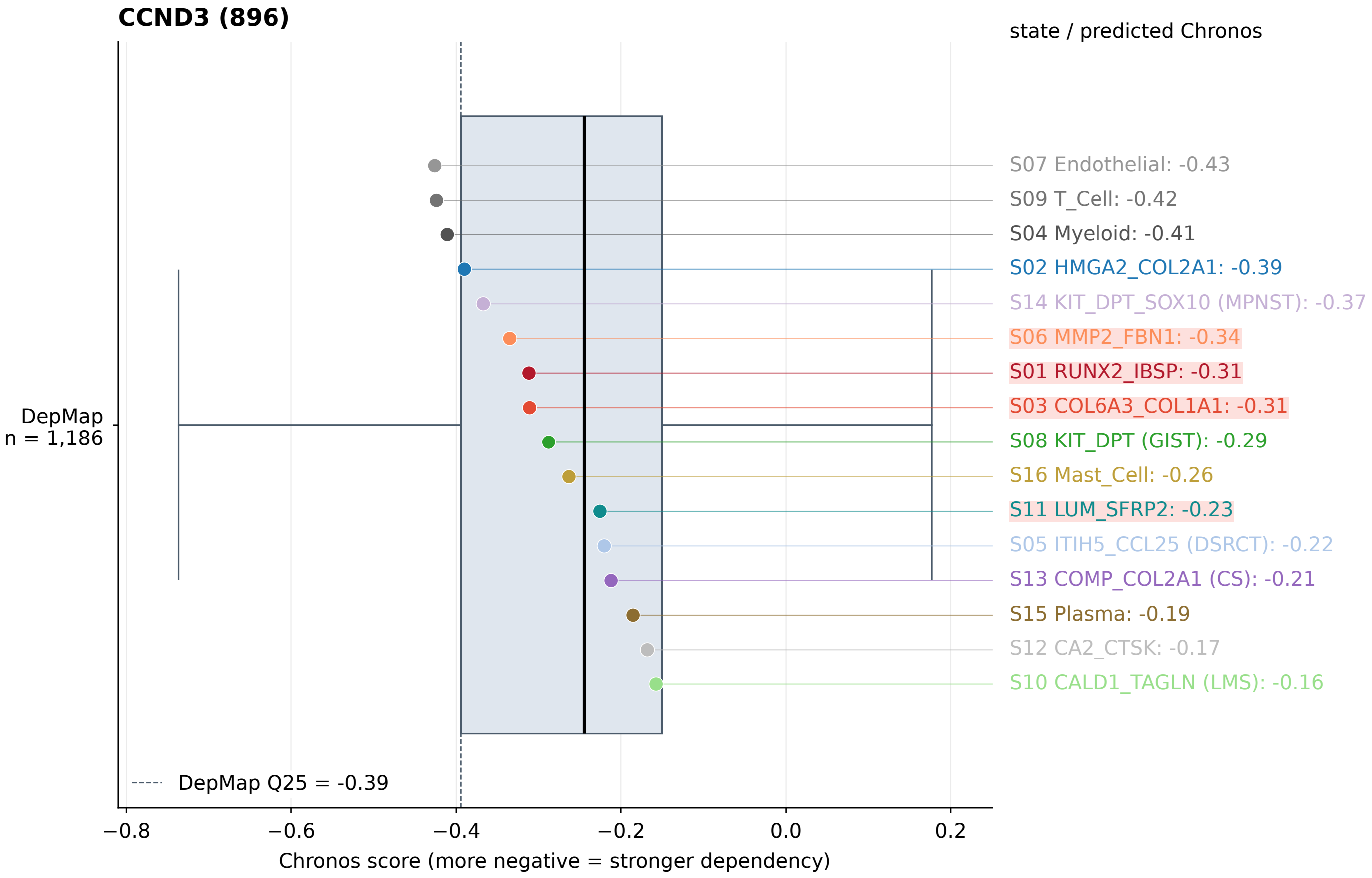

CCND3 (896)
state / predicted Chronos
S07 Endothelial: -0.43
S09 T_Cell: -0.42
S04 Myeloid: -0.41
S02 HMGA2_COL2A1: -0.39
S14 KIT_DPT_SOX10 (MPNST): -0.37
S06 MMP2_FBN1: -0.34
S01 RUNX2_IBSP: -0.31
S03 COL6A3_COL1A1: -0.31
S08 KIT_DPT (GIST): -0.29
S16 Mast_Cell: -0.26
S11 LUM_SFRP2: -0.23
S05 ITIH5_CCL25 (DSRCT): -0.22
S13 COMP_COL2A1 (CS): -0.21
S15 Plasma: -0.19
S12 CA2_CTSK: -0.17
S10 CALD1_TAGLN (LMS): -0.16
DepMap
n = 1,186
DepMap Q25 = -0.39
−0.8
−0.6
−0.4
−0.2
0.0
0.2
Chronos score (more negative = stronger dependency)

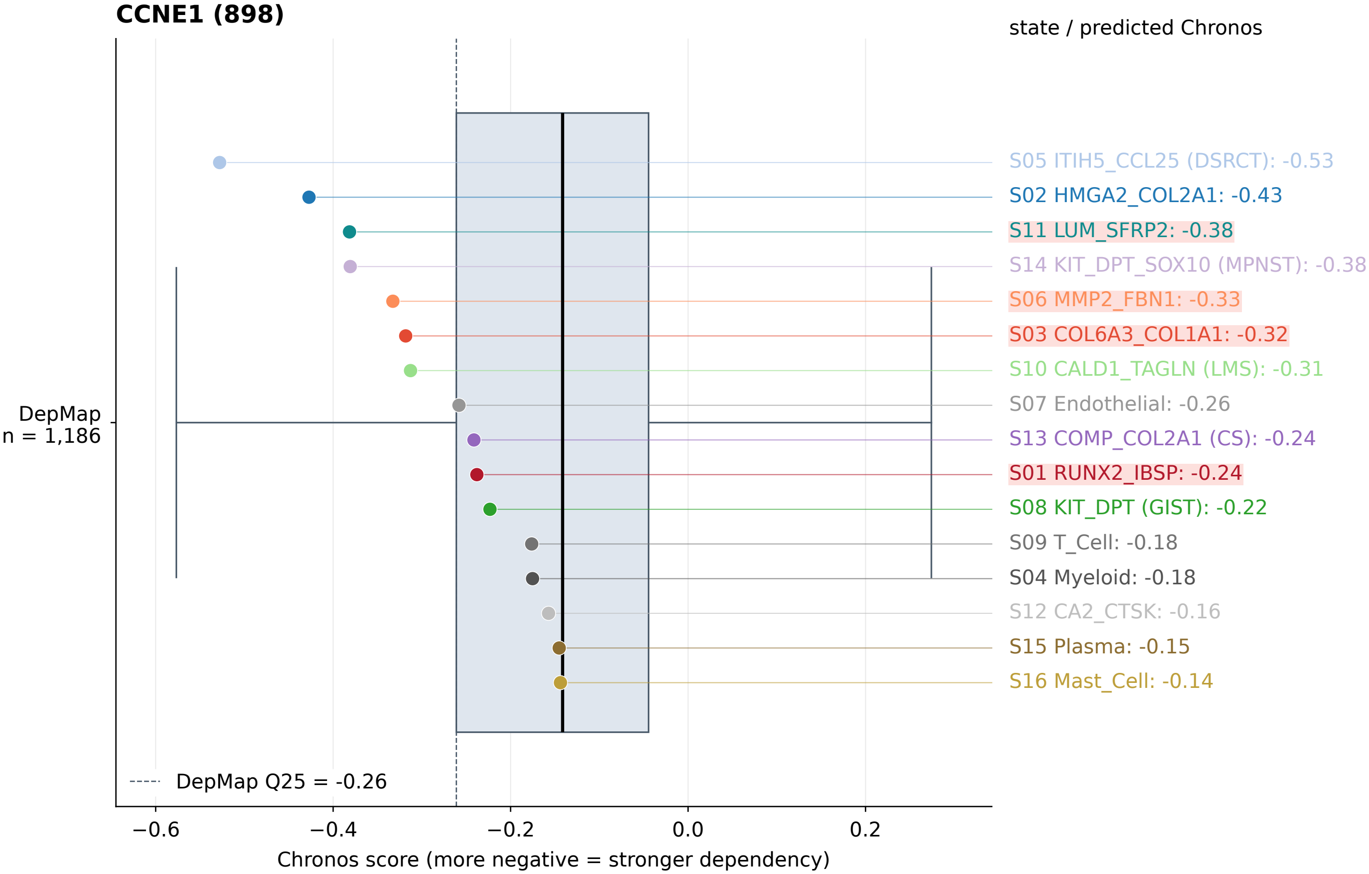

CCNE1 (898)
state / predicted Chronos
S05 ITIH5_CCL25 (DSRCT): -0.53
S02 HMGA2_COL2A1: -0.43
S11 LUM_SFRP2: -0.38
S14 KIT_DPT_SOX10 (MPNST): -0.38
S06 MMP2_FBN1: -0.33
S03 COL6A3_COL1A1: -0.32
S10 CALD1_TAGLN (LMS): -0.31
S07 Endothelial: -0.26
S13 COMP_COL2A1 (CS): -0.24
S01 RUNX2_IBSP: -0.24
S08 KIT_DPT (GIST): -0.22
S09 T_Cell: -0.18
S04 Myeloid: -0.18
S12 CA2_CTSK: -0.16
S15 Plasma: -0.15
S16 Mast_Cell: -0.14
DepMap
n = 1,186
DepMap Q25 = -0.26
−0.6
−0.4
−0.2
0.0
0.2
Chronos score (more negative = stronger dependency)

### CCNK (8812)

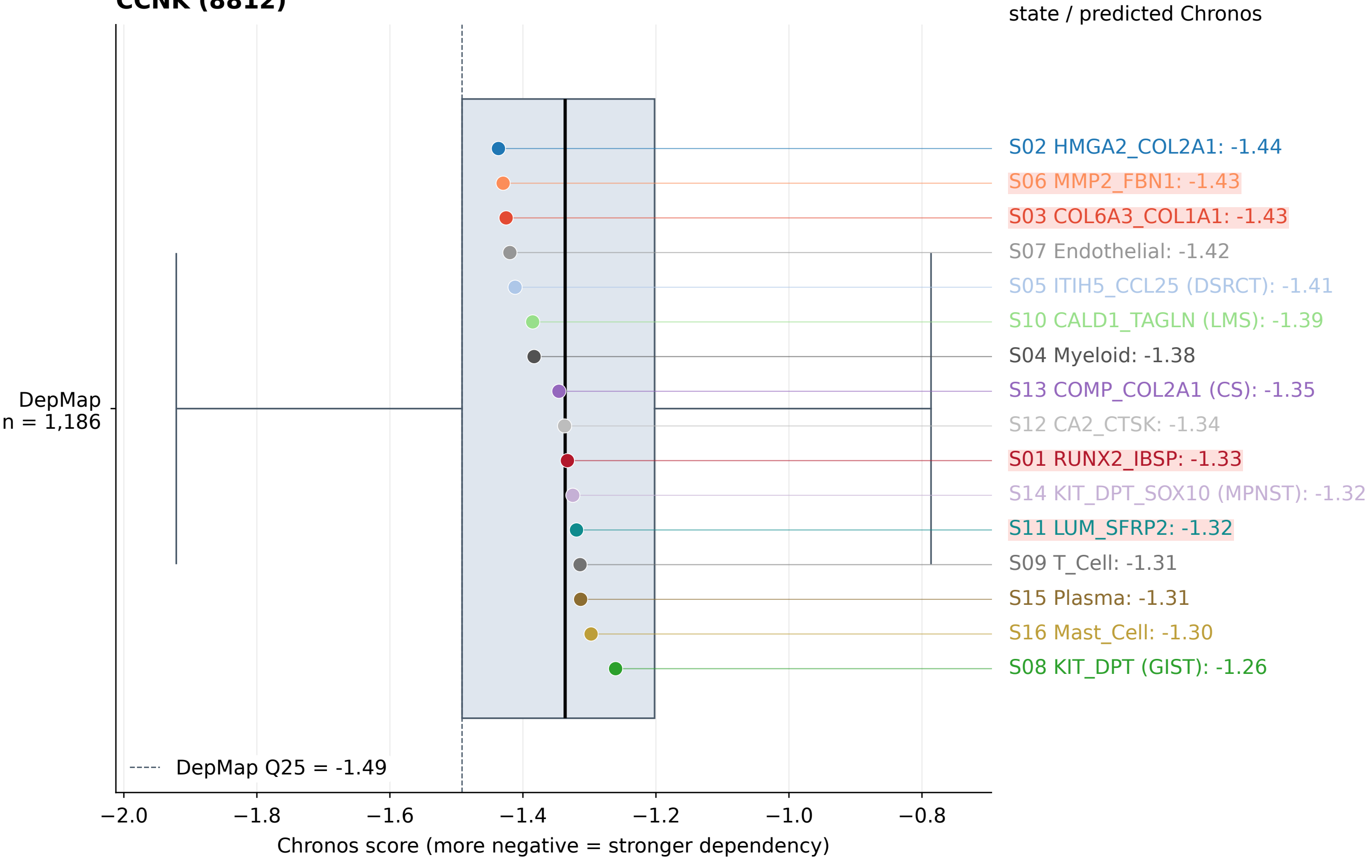

state / predicted Chronos
S02 HMGA2_COL2A1: -1.44
S06 MMP2_FBN1: -1.43
S03 COL6A3_COL1A1: -1.43
S07 Endothelial: -1.42
S05 ITIH5_CCL25 (DSRCT): -1.41
S10 CALD1_TAGLN (LMS): -1.39
S04 Myeloid: -1.38
S13 COMP_COL2A1 (CS): -1.35
S12 CA2_CTSK: -1.34
S01 RUNX2_IBSP: -1.33
S14 KIT_DPT_SOX10 (MPNST): -1.32
S11 LUM_SFRP2: -1.32
S09 T_Cell: -1.31
S15 Plasma: -1.31
S16 Mast_Cell: -1.30
S08 KIT_DPT (GIST): -1.26
DepMap
n = 1,186
DepMap Q25 = -1.49
−2.0
−1.8
−1.6
−1.4
−1.2
−1.0
−0.8
Chronos score (more negative = stronger dependency)

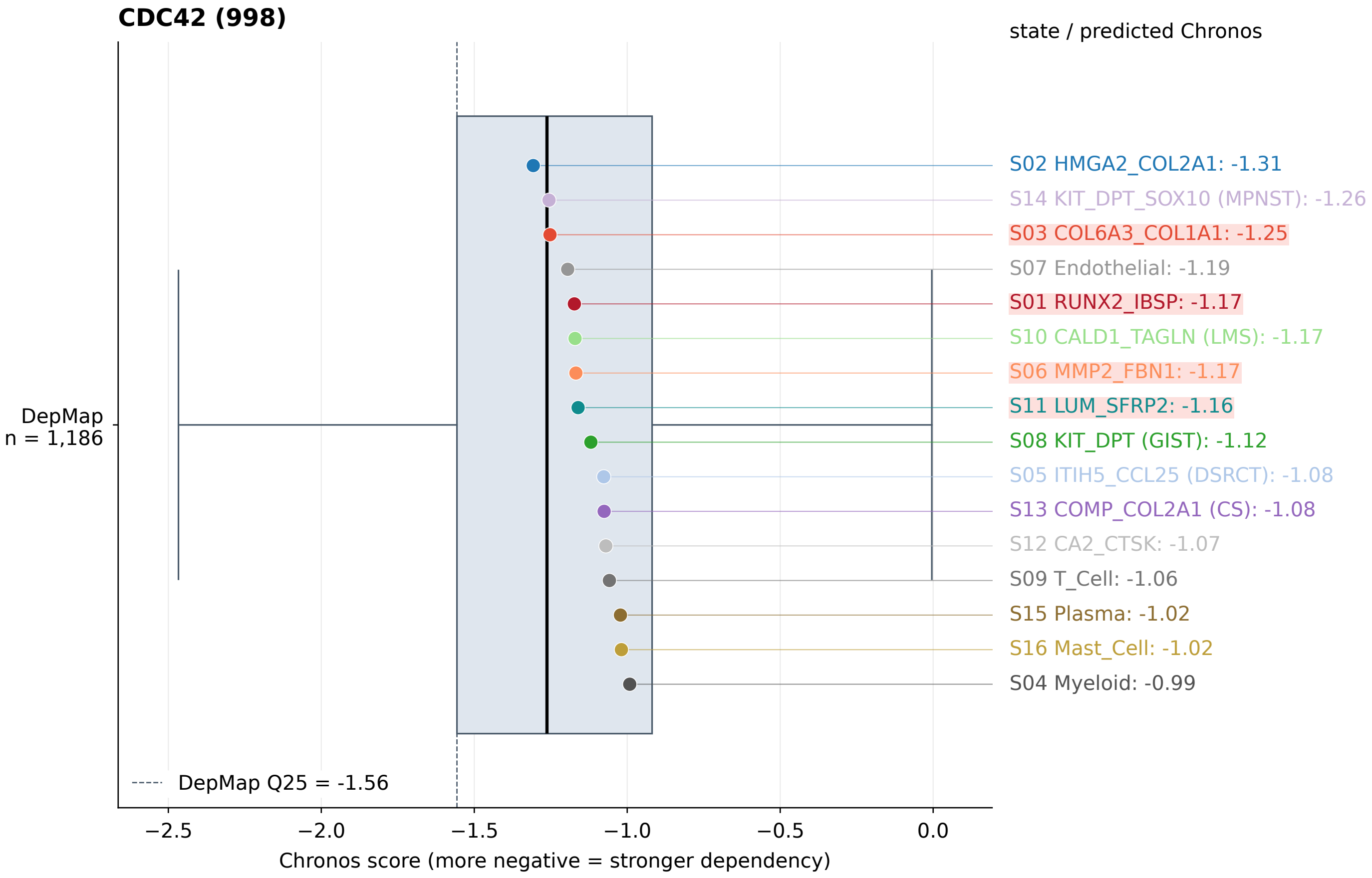

CDC42 (998)
state / predicted Chronos
S02 HMGA2_COL2A1: -1.31
S14 KIT_DPT_SOX10 (MPNST): -1.26
S03 COL6A3_COL1A1: -1.25
S07 Endothelial: -1.19
S01 RUNX2_IBSP: -1.17
S10 CALD1_TAGLN (LMS): -1.17
S06 MMP2_FBN1: -1.17
S11 LUM_SFRP2: -1.16
S08 KIT_DPT (GIST): -1.12
S05 ITIH5_CCL25 (DSRCT): -1.08
S13 COMP_COL2A1 (CS): -1.08
S12 CA2_CTSK: -1.07
S09 T_Cell: -1.06
S15 Plasma: -1.02
S16 Mast_Cell: -1.02
S04 Myeloid: -0.99
DepMap
n = 1,186
DepMap Q25 = -1.56
−2.5 −2.0 −1.5 −1.0 −0.5 0.0
Chronos score (more negative = stronger dependency)

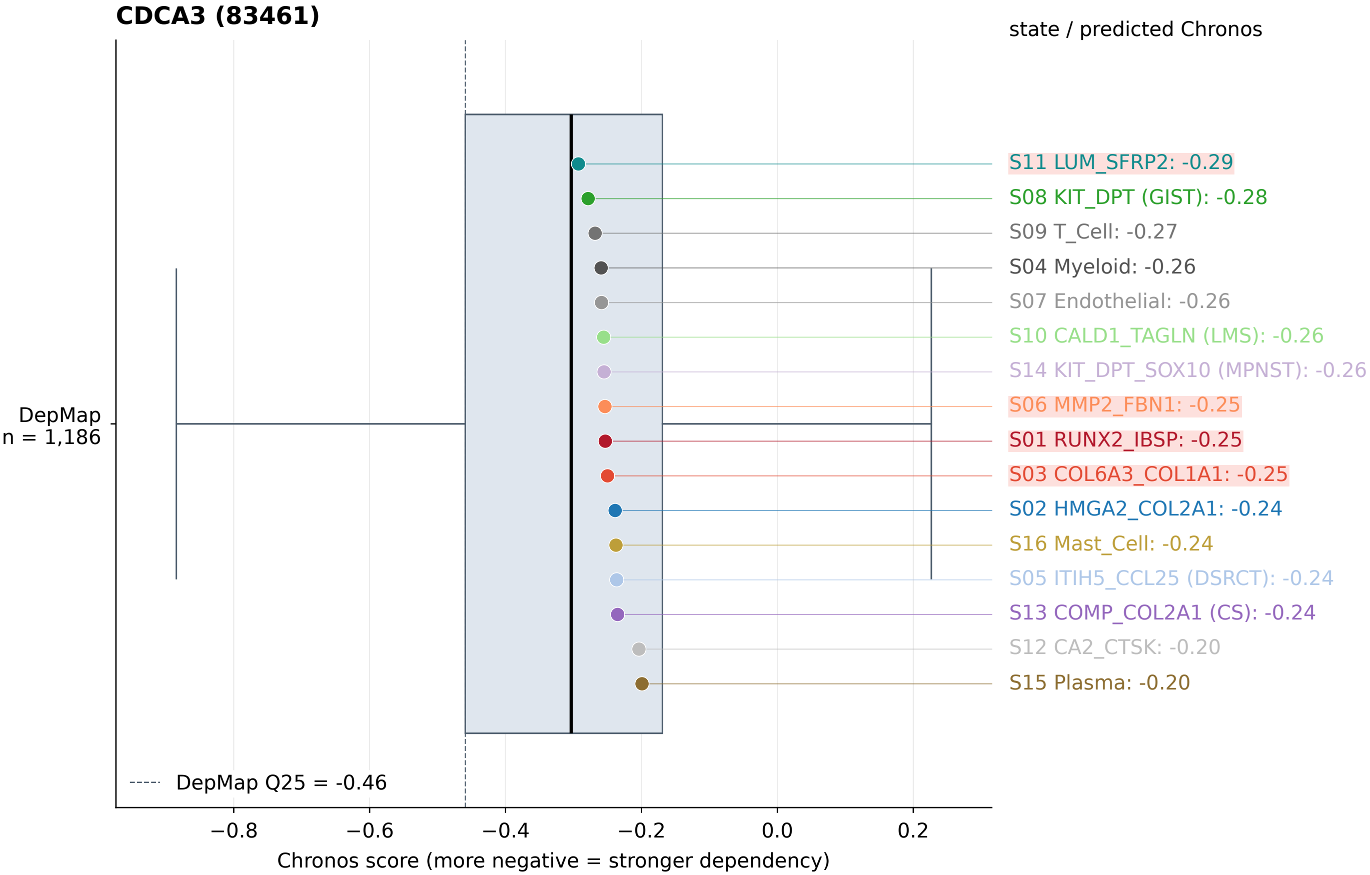

CDCA3 (83461)
state / predicted Chronos
S11 LUM_SFRP2: -0.29
S08 KIT_DPT (GIST): -0.28
S09 T_Cell: -0.27
S04 Myeloid: -0.26
S07 Endothelial: -0.26
S10 CALD1_TAGLN (LMS): -0.26
S14 KIT_DPT_SOX10 (MPNST): -0.26
S06 MMP2_FBN1: -0.25
S01 RUNX2_IBSP: -0.25
S03 COL6A3_COL1A1: -0.25
S02 HMGA2_COL2A1: -0.24
S16 Mast_Cell: -0.24
S05 ITIH5_CCL25 (DSRCT): -0.24
S13 COMP_COL2A1 (CS): -0.24
S12 CA2_CTSK: -0.20
S15 Plasma: -0.20
DepMap
n = 1,186
DepMap Q25 = -0.46
−0.8 −0.6 −0.4 −0.2 0.0 0.2
Chronos score (more negative = stronger dependency)

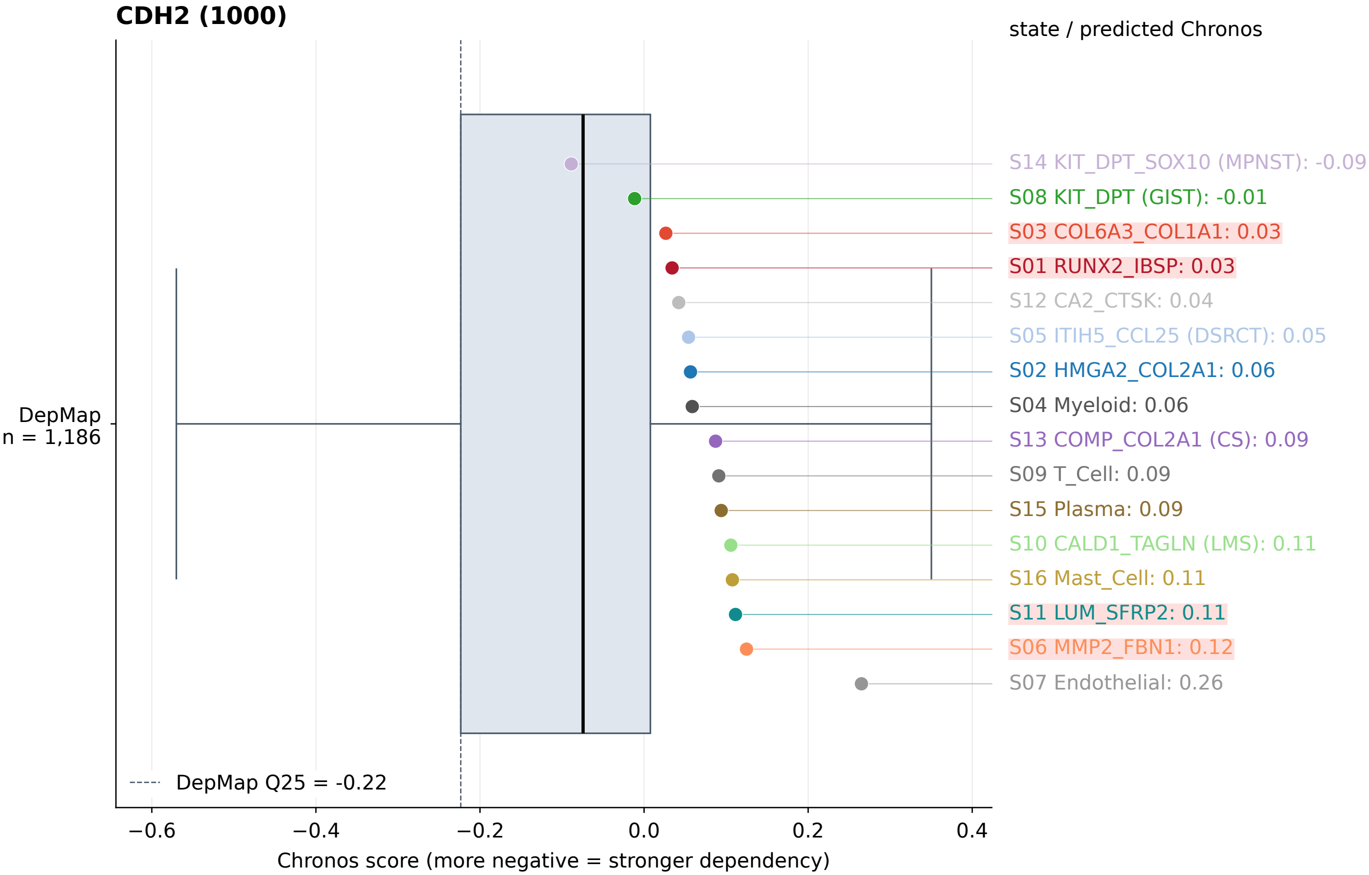

CDH2 (1000)
state / predicted Chronos
S14 KIT_DPT_SOX10 (MPNST): -0.09
S08 KIT_DPT (GIST): -0.01
S03 COL6A3_COL1A1: 0.03
S01 RUNX2_IBSP: 0.03
S12 CA2_CTSK: 0.04
S05 ITIH5_CCL25 (DSRCT): 0.05
S02 HMGA2_COL2A1: 0.06
S04 Myeloid: 0.06
S13 COMP_COL2A1 (CS): 0.09
S09 T_Cell: 0.09
S15 Plasma: 0.09
S10 CALD1_TAGLN (LMS): 0.11
S16 Mast_Cell: 0.11
S11 LUM_SFRP2: 0.11
S06 MMP2_FBN1: 0.12
S07 Endothelial: 0.26
DepMap
n = 1,186
DepMap Q25 = -0.22
−0.6 −0.4 −0.2 0.0 0.2 0.4
Chronos score (more negative = stronger dependency)

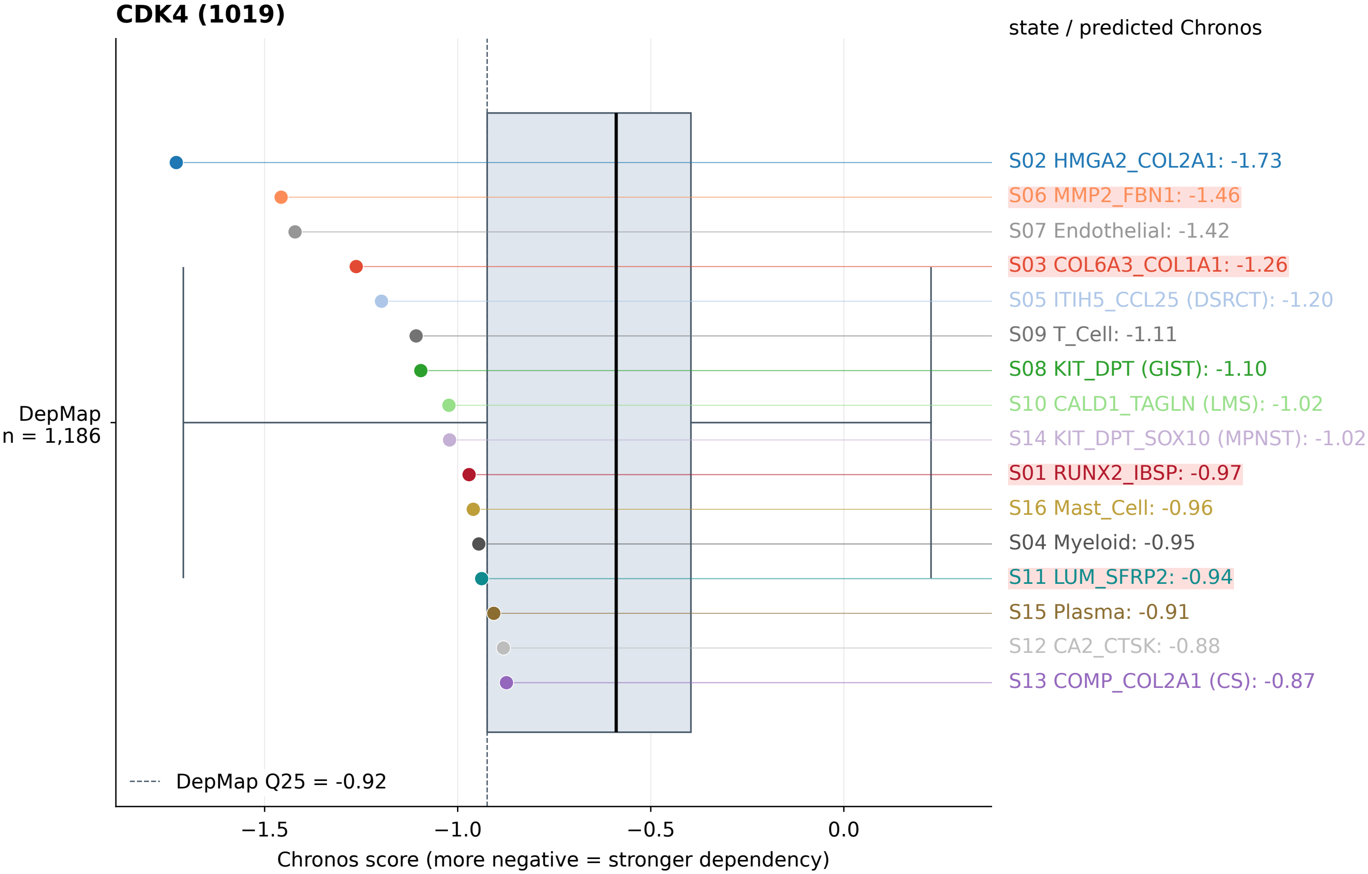

CDK4 (1019)
state / predicted Chronos
S02 HMGA2_COL2A1: -1.73
S06 MMP2_FBN1: -1.46
S07 Endothelial: -1.42
S03 COL6A3_COL1A1: -1.26
S05 ITIH5_CCL25 (DSRCT): -1.20
S09 T_Cell: -1.11
S08 KIT_DPT (GIST): -1.10
S10 CALD1_TAGLN (LMS): -1.02
S14 KIT_DPT_SOX10 (MPNST): -1.02
S01 RUNX2_IBSP: -0.97
S16 Mast_Cell: -0.96
S04 Myeloid: -0.95
S11 LUM_SFRP2: -0.94
S15 Plasma: -0.91
S12 CA2_CTSK: -0.88
S13 COMP_COL2A1 (CS): -0.87
DepMap
n = 1,186
DepMap Q25 = -0.92
−1.5
−1.0
−0.5
0.0
Chronos score (more negative = stronger dependency)

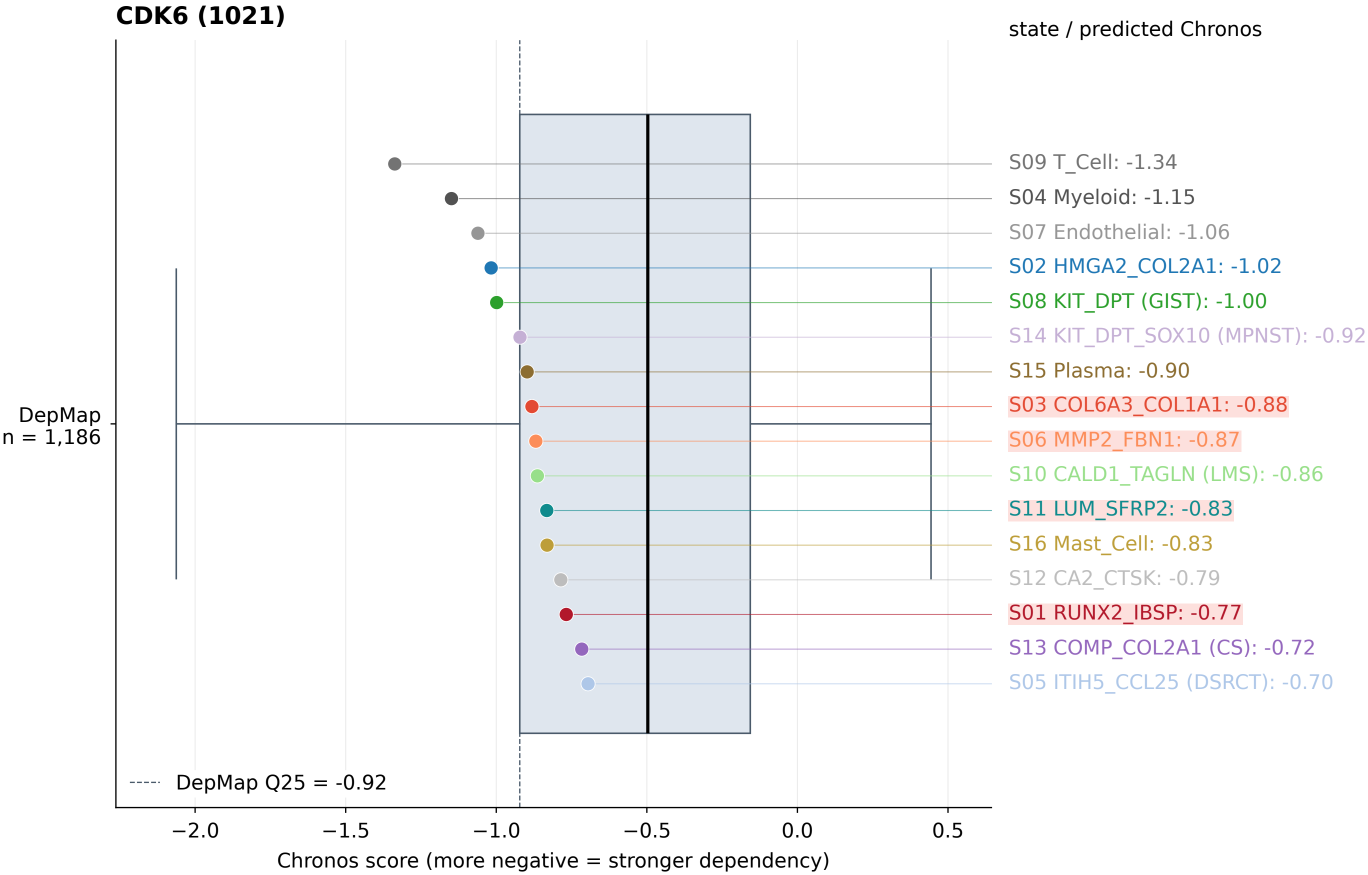

CDK6 (1021)
state / predicted Chronos
S09 T_Cell: -1.34
S04 Myeloid: -1.15
S07 Endothelial: -1.06
S02 HMGA2_COL2A1: -1.02
S08 KIT_DPT (GIST): -1.00
S14 KIT_DPT_SOX10 (MPNST): -0.92
S15 Plasma: -0.90
S03 COL6A3_COL1A1: -0.88
S06 MMP2_FBN1: -0.87
S10 CALD1_TAGLN (LMS): -0.86
S11 LUM_SFRP2: -0.83
S16 Mast_Cell: -0.83
S12 CA2_CTSK: -0.79
S01 RUNX2_IBSP: -0.77
S13 COMP_COL2A1 (CS): -0.72
S05 ITIH5_CCL25 (DSRCT): -0.70
DepMap
n = 1,186
DepMap Q25 = -0.92
−2.0
−1.5
−1.0
−0.5
0.0
0.5
Chronos score (more negative = stronger dependency)

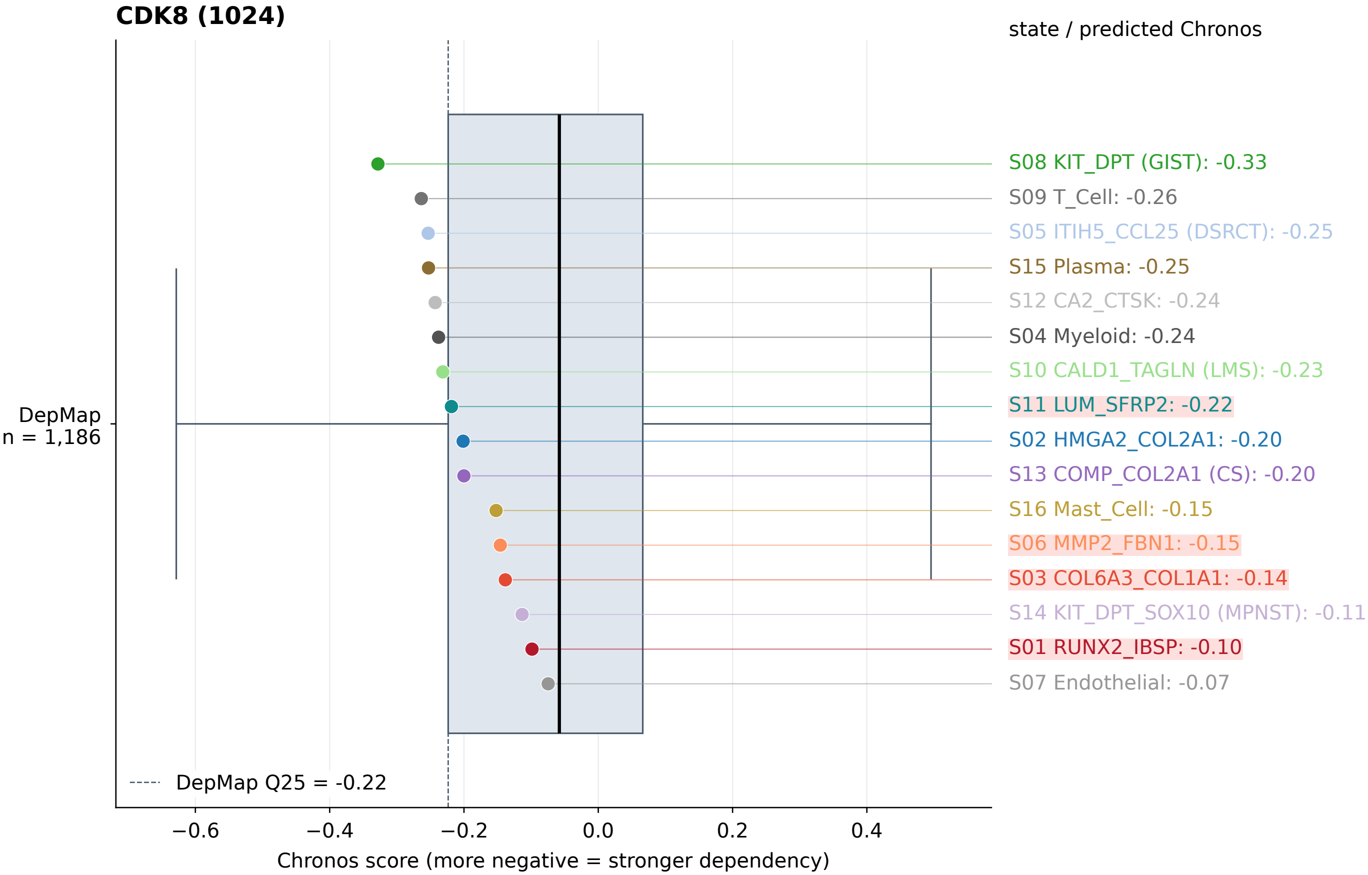

CDK8 (1024)
state / predicted Chronos
S08 KIT_DPT (GIST): -0.33
S09 T_Cell: -0.26
S05 ITIH5_CCL25 (DSRCT): -0.25
S15 Plasma: -0.25
S12 CA2_CTSK: -0.24
S04 Myeloid: -0.24
S10 CALD1_TAGLN (LMS): -0.23
S11 LUM_SFRP2: -0.22
S02 HMGA2_COL2A1: -0.20
S13 COMP_COL2A1 (CS): -0.20
S16 Mast_Cell: -0.15
S06 MMP2_FBN1: -0.15
S03 COL6A3_COL1A1: -0.14
S14 KIT_DPT_SOX10 (MPNST): -0.11
S01 RUNX2_IBSP: -0.10
S07 Endothelial: -0.07
DepMap
n = 1,186
DepMap Q25 = -0.22
−0.6
−0.4
−0.2
0.0
0.2
0.4
Chronos score (more negative = stronger dependency)

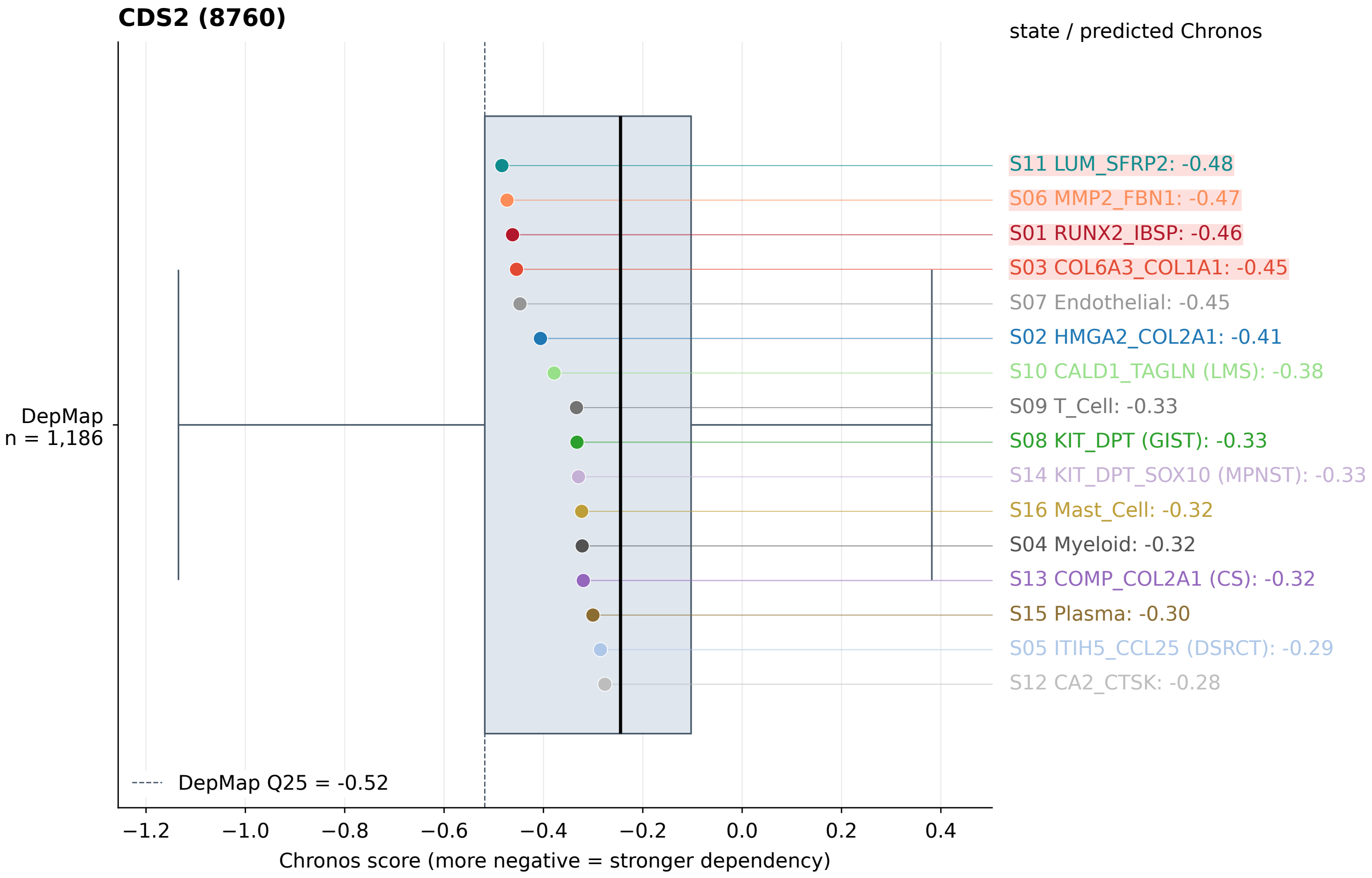

CDS2 (8760)
state / predicted Chronos
S11 LUM_SFRP2: -0.48
S06 MMP2_FBN1: -0.47
S01 RUNX2_IBSP: -0.46
S03 COL6A3_COL1A1: -0.45
S07 Endothelial: -0.45
S02 HMGA2_COL2A1: -0.41
S10 CALD1_TAGLN (LMS): -0.38
S09 T_Cell: -0.33
S08 KIT_DPT (GIST): -0.33
S14 KIT_DPT_SOX10 (MPNST): -0.33
S16 Mast_Cell: -0.32
S04 Myeloid: -0.32
S13 COMP_COL2A1 (CS): -0.32
S15 Plasma: -0.30
S05 ITIH5_CCL25 (DSRCT): -0.29
S12 CA2_CTSK: -0.28
DepMap
n = 1,186
DepMap Q25 = -0.52
−1.2 −1.0 −0.8 −0.6 −0.4 −0.2 0.0 0.2 0.4
Chronos score (more negative = stronger dependency)

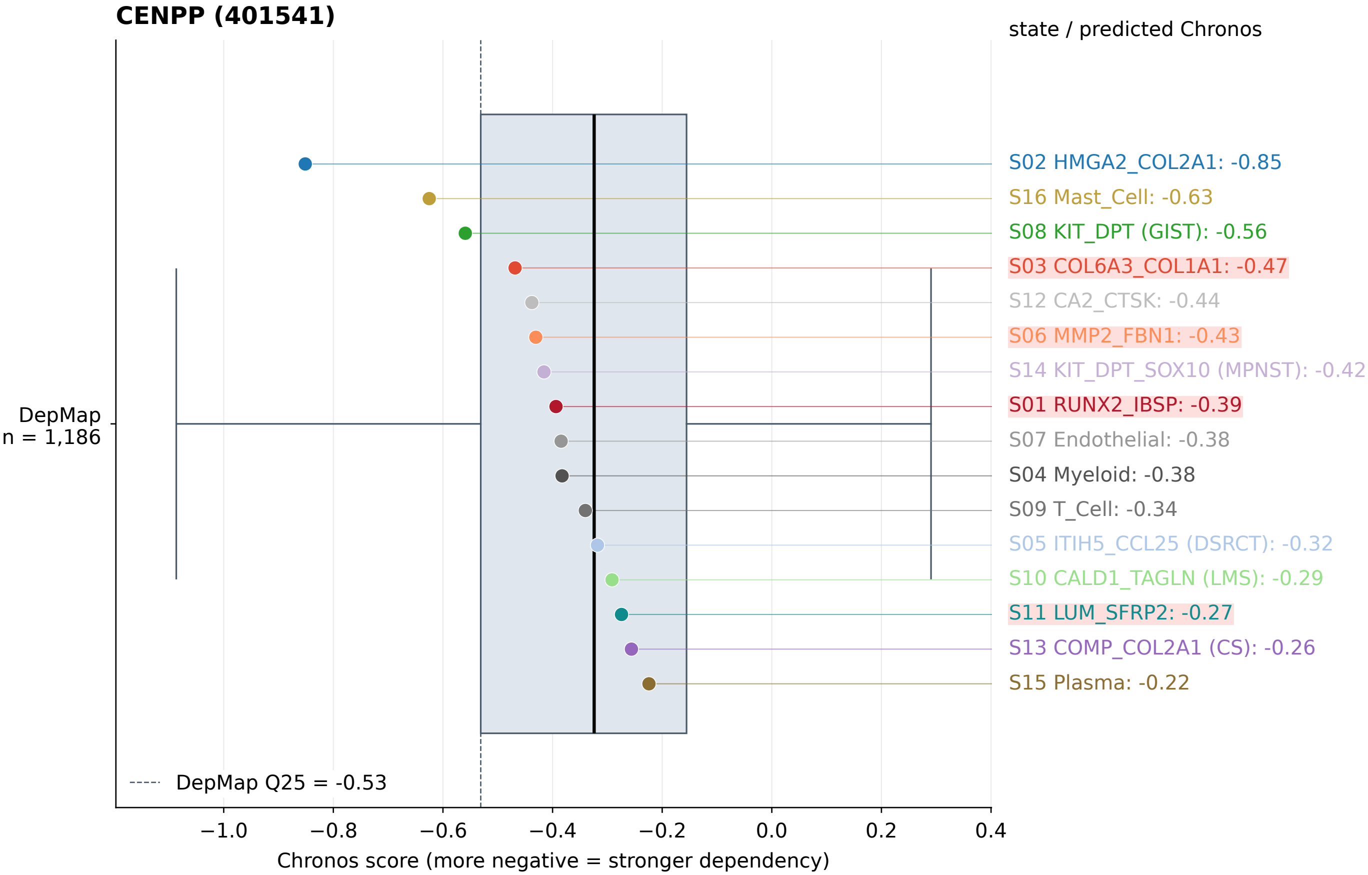

CENPP (401541)
state / predicted Chronos
S02 HMGA2_COL2A1: -0.85
S16 Mast_Cell: -0.63
S08 KIT_DPT (GIST): -0.56
S03 COL6A3_COL1A1: -0.47
S12 CA2_CTSK: -0.44
S06 MMP2_FBN1: -0.43
S14 KIT_DPT_SOX10 (MPNST): -0.42
S01 RUNX2_IBSP: -0.39
S07 Endothelial: -0.38
S04 Myeloid: -0.38
S09 T_Cell: -0.34
S05 ITIH5_CCL25 (DSRCT): -0.32
S10 CALD1_TAGLN (LMS): -0.29
S11 LUM_SFRP2: -0.27
S13 COMP_COL2A1 (CS): -0.26
S15 Plasma: -0.22
DepMap
n = 1,186
DepMap Q25 = -0.53
−1.0 −0.8 −0.6 −0.4 −0.2 0.0 0.2 0.4
Chronos score (more negative = stronger dependency)

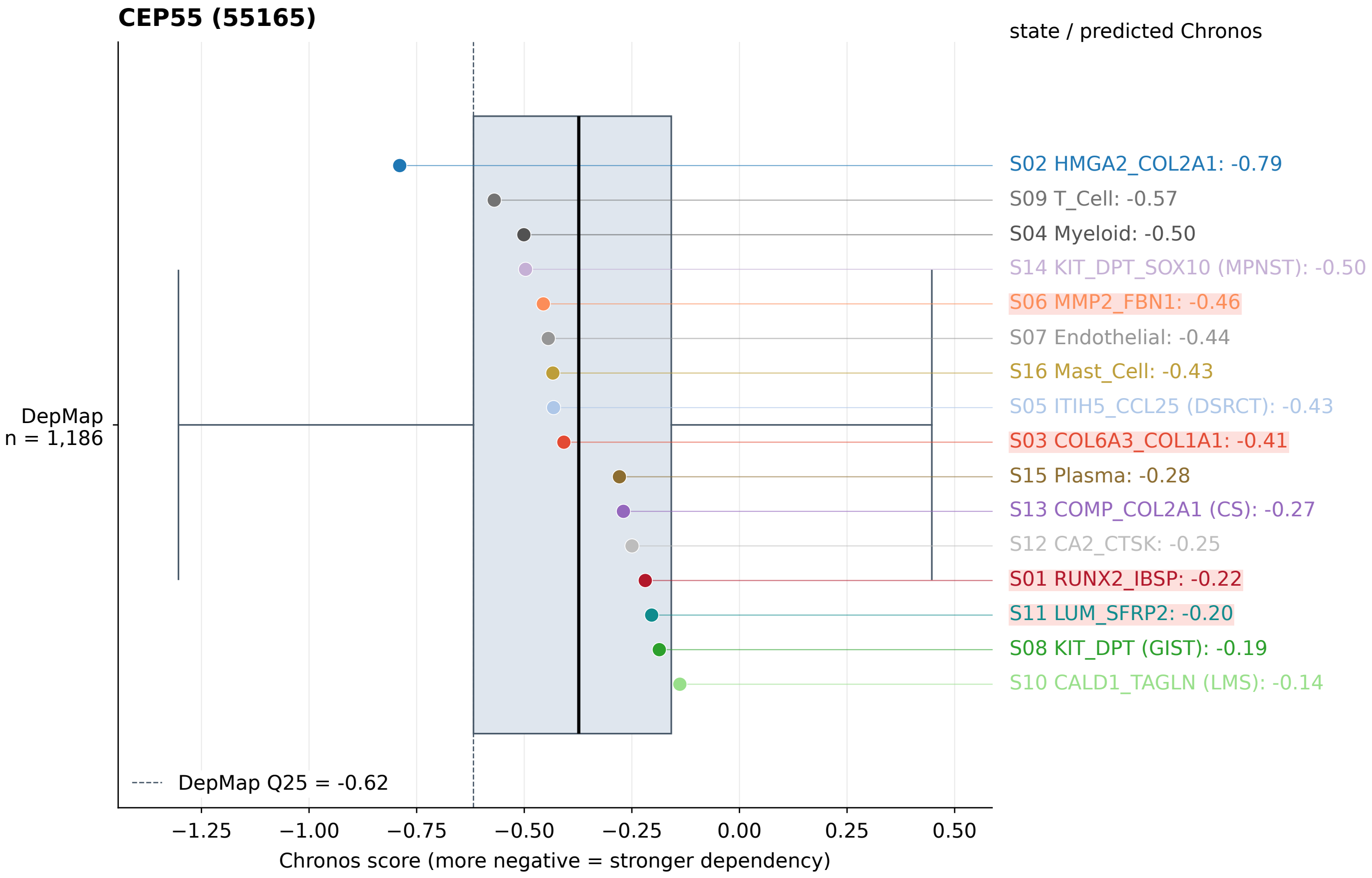

CEP55 (55165)
state / predicted Chronos
S02 HMGA2_COL2A1: -0.79
S09 T_Cell: -0.57
S04 Myeloid: -0.50
S14 KIT_DPT_SOX10 (MPNST): -0.50
S06 MMP2_FBN1: -0.46
S07 Endothelial: -0.44
S16 Mast_Cell: -0.43
S05 ITIH5_CCL25 (DSRCT): -0.43
S03 COL6A3_COL1A1: -0.41
S15 Plasma: -0.28
S13 COMP_COL2A1 (CS): -0.27
S12 CA2_CTSK: -0.25
S01 RUNX2_IBSP: -0.22
S11 LUM_SFRP2: -0.20
S08 KIT_DPT (GIST): -0.19
S10 CALD1_TAGLN (LMS): -0.14
DepMap
n = 1,186
DepMap Q25 = -0.62
−1.25 −1.00 −0.75 −0.50 −0.25 0.00 0.25 0.50
Chronos score (more negative = stronger dependency)

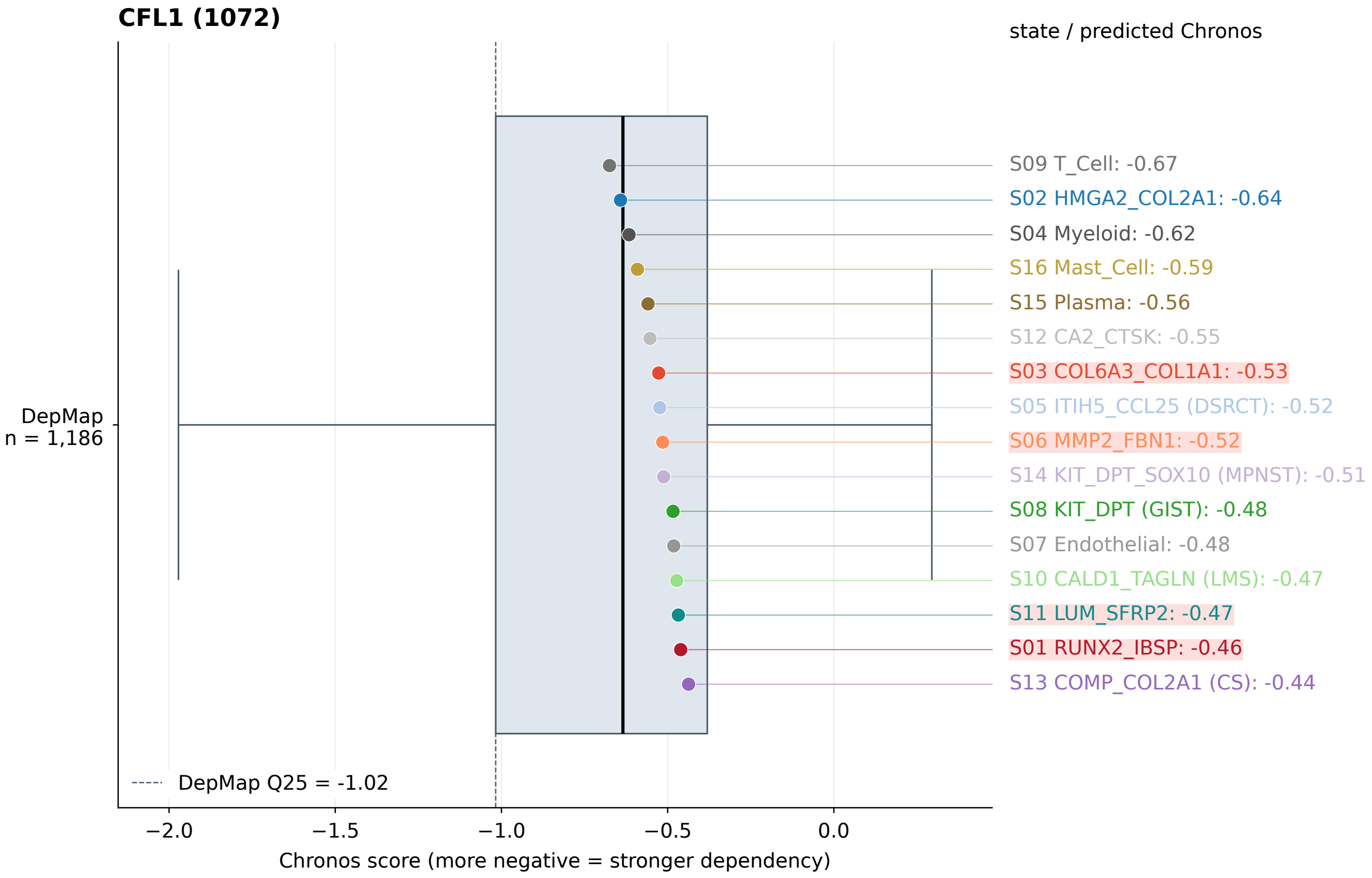

CFL1 (1072)
state / predicted Chronos
S09 T_Cell: -0.67
S02 HMGA2_COL2A1: -0.64
S04 Myeloid: -0.62
S16 Mast_Cell: -0.59
S15 Plasma: -0.56
S12 CA2_CTSK: -0.55
S03 COL6A3_COL1A1: -0.53
S05 ITIH5_CCL25 (DSRCT): -0.52
S06 MMP2_FBN1: -0.52
S14 KIT_DPT_SOX10 (MPNST): -0.51
S08 KIT_DPT (GIST): -0.48
S07 Endothelial: -0.48
S10 CALD1_TAGLN (LMS): -0.47
S11 LUM_SFRP2: -0.47
S01 RUNX2_IBSP: -0.46
S13 COMP_COL2A1 (CS): -0.44
DepMap
n = 1,186
DepMap Q25 = -1.02
−2.0
−1.5
−1.0
−0.5
0.0
Chronos score (more negative = stronger dependency)

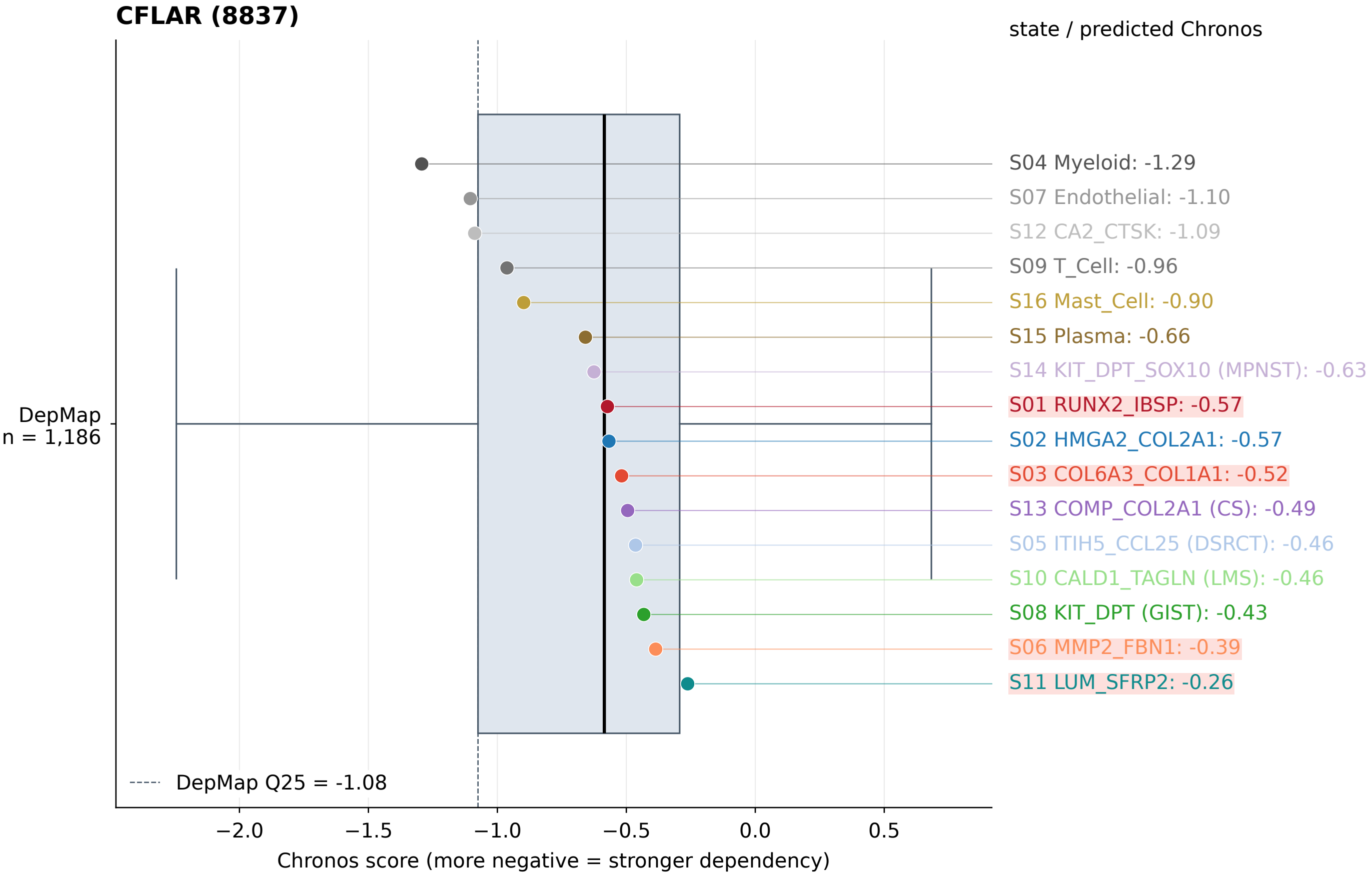

CFLAR (8837)
state / predicted Chronos
S04 Myeloid: -1.29
S07 Endothelial: -1.10
S12 CA2_CTSK: -1.09
S09 T_Cell: -0.96
S16 Mast_Cell: -0.90
S15 Plasma: -0.66
S14 KIT_DPT_SOX10 (MPNST): -0.63
S01 RUNX2_IBSP: -0.57
S02 HMGA2_COL2A1: -0.57
S03 COL6A3_COL1A1: -0.52
S13 COMP_COL2A1 (CS): -0.49
S05 ITIH5_CCL25 (DSRCT): -0.46
S10 CALD1_TAGLN (LMS): -0.46
S08 KIT_DPT (GIST): -0.43
S06 MMP2_FBN1: -0.39
S11 LUM_SFRP2: -0.26
DepMap
n = 1,186
DepMap Q25 = -1.08
−2.0
−1.5
−1.0
−0.5
0.0
0.5
Chronos score (more negative = stronger dependency)

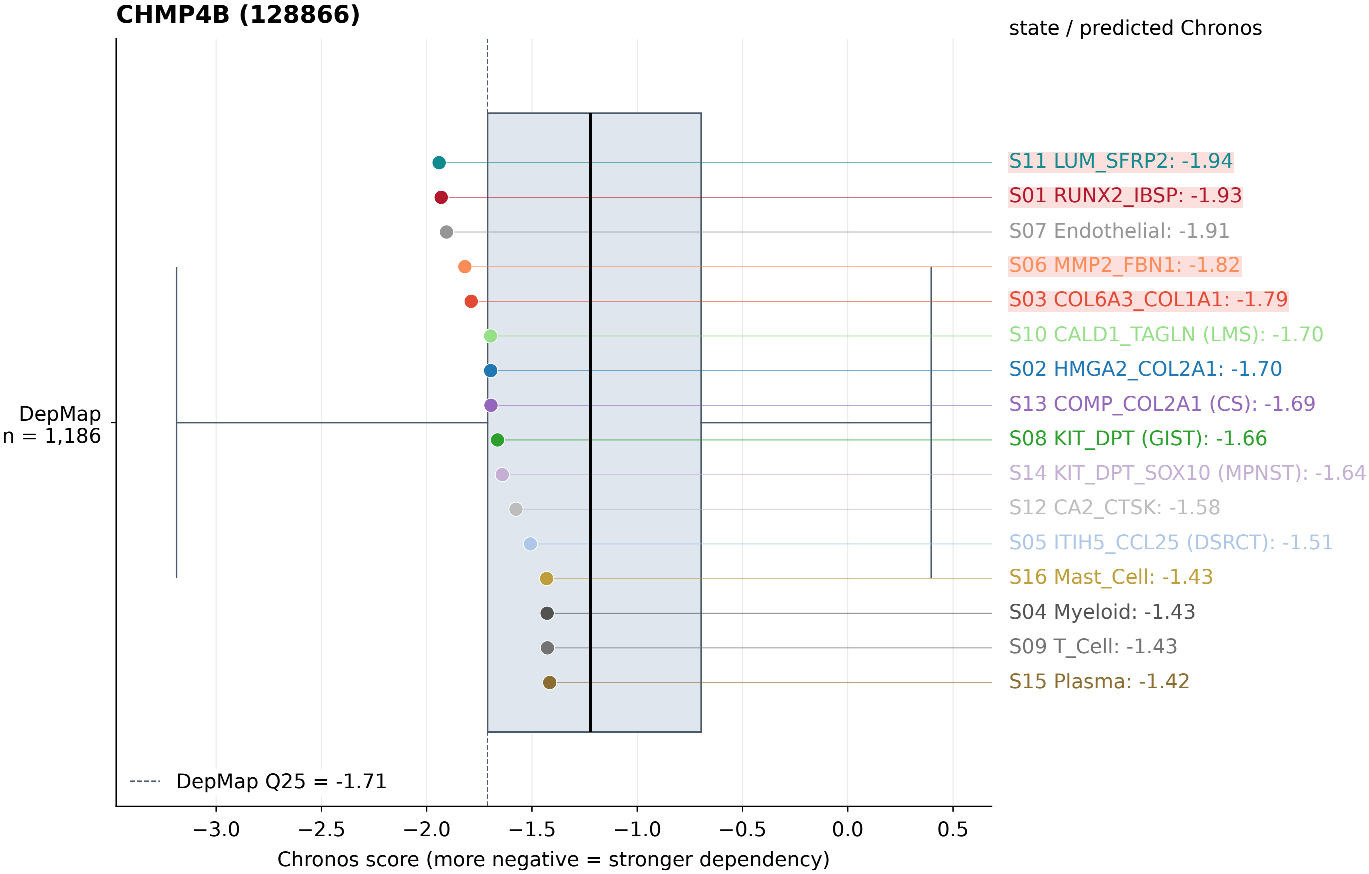

CHMP4B (128866)
state / predicted Chronos
S11 LUM_SFRP2: -1.94
S01 RUNX2_IBSP: -1.93
S07 Endothelial: -1.91
S06 MMP2_FBN1: -1.82
S03 COL6A3_COL1A1: -1.79
S10 CALD1_TAGLN (LMS): -1.70
S02 HMGA2_COL2A1: -1.70
S13 COMP_COL2A1 (CS): -1.69
S08 KIT_DPT (GIST): -1.66
S14 KIT_DPT_SOX10 (MPNST): -1.64
S12 CA2_CTSK: -1.58
S05 ITIH5_CCL25 (DSRCT): -1.51
S16 Mast_Cell: -1.43
S04 Myeloid: -1.43
S09 T_Cell: -1.43
S15 Plasma: -1.42
DepMap
n = 1,186
DepMap Q25 = -1.71
−3.0
−2.5
−2.0
−1.5
−1.0
−0.5
0.0
0.5
Chronos score (more negative = stronger dependency)

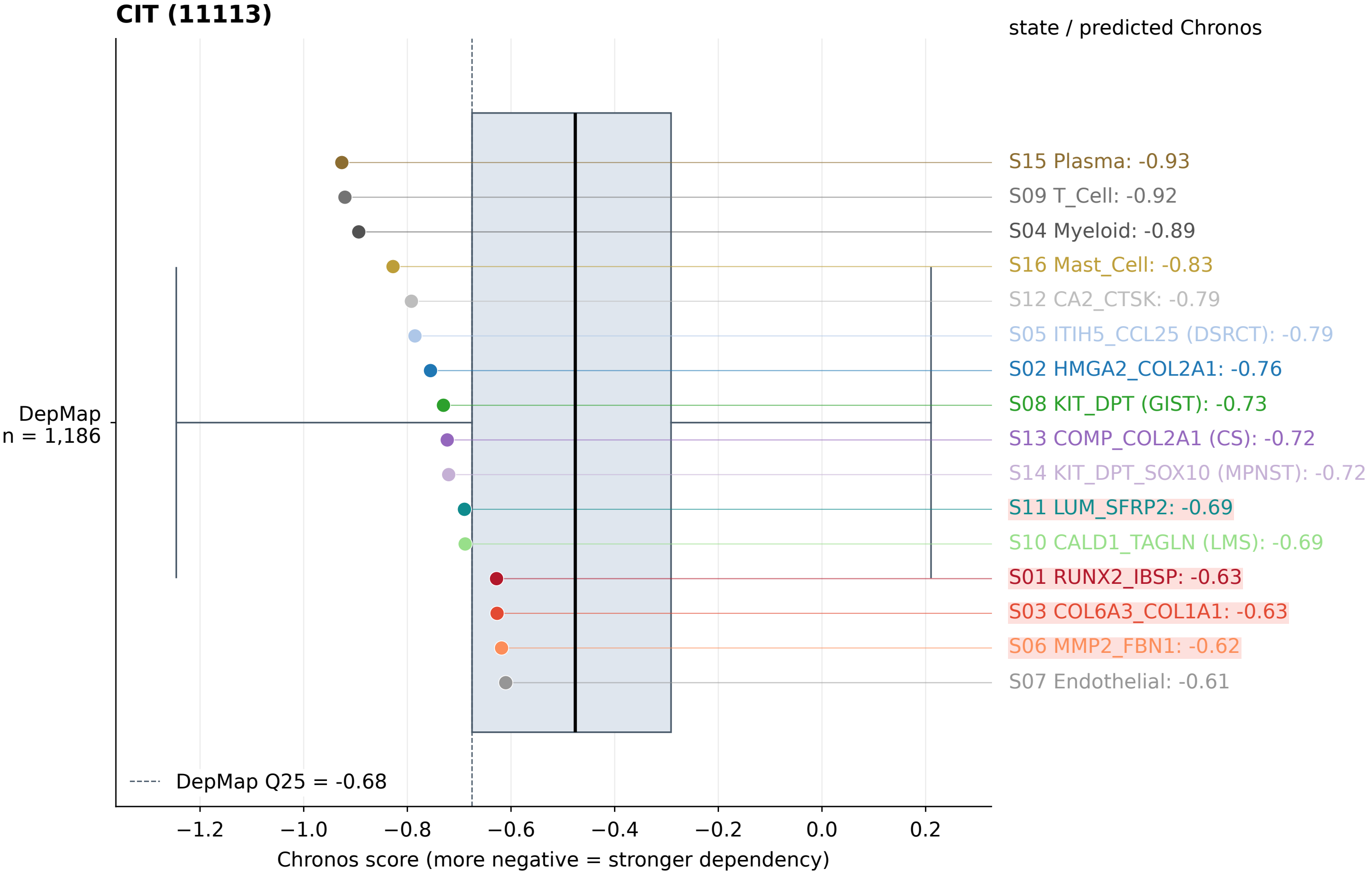

CIT (11113)
state / predicted Chronos
S15 Plasma: -0.93
S09 T_Cell: -0.92
S04 Myeloid: -0.89
S16 Mast_Cell: -0.83
S12 CA2_CTSK: -0.79
S05 ITIH5_CCL25 (DSRCT): -0.79
S02 HMGA2_COL2A1: -0.76
S08 KIT_DPT (GIST): -0.73
S13 COMP_COL2A1 (CS): -0.72
S14 KIT_DPT_SOX10 (MPNST): -0.72
S11 LUM_SFRP2: -0.69
S10 CALD1_TAGLN (LMS): -0.69
S01 RUNX2_IBSP: -0.63
S03 COL6A3_COL1A1: -0.63
S06 MMP2_FBN1: -0.62
S07 Endothelial: -0.61
DepMap
n = 1,186
DepMap Q25 = -0.68
−1.2 −1.0 −0.8 −0.6 −0.4 −0.2 0.0 0.2
Chronos score (more negative = stronger dependency)

### CMPK1 (51727)

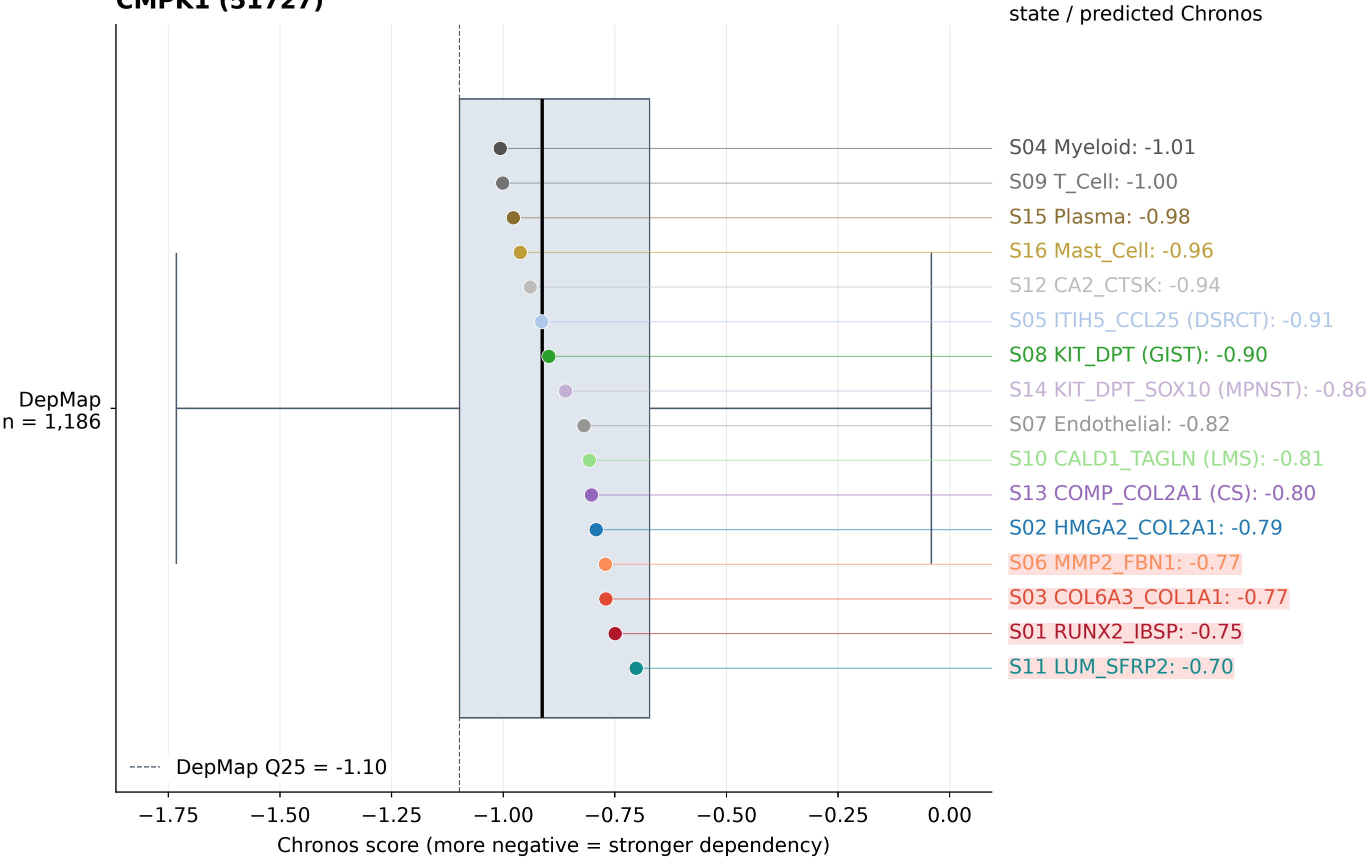


state / predicted Chronos
S04 Myeloid: -1.01
S09 T_Cell: -1.00
S15 Plasma: -0.98
S16 Mast_Cell: -0.96
S12 CA2_CTSK: -0.94
S05 ITIH5_CCL25 (DSRCT): -0.91
S08 KIT_DPT (GIST): -0.90
S14 KIT_DPT_SOX10 (MPNST): -0.86
S07 Endothelial: -0.82
S10 CALD1_TAGLN (LMS): -0.81
S13 COMP_COL2A1 (CS): -0.80
S02 HMGA2_COL2A1: -0.79
S06 MMP2_FBN1: -0.77
S03 COL6A3_COL1A1: -0.77
S01 RUNX2_IBSP: -0.75
S11 LUM_SFRP2: -0.70
DepMap
n = 1,186
DepMap Q25 = -1.10
−1.75 −1.50 −1.25 −1.00 −0.75 −0.50 −0.25 0.00
Chronos score (more negative = stronger dependency)

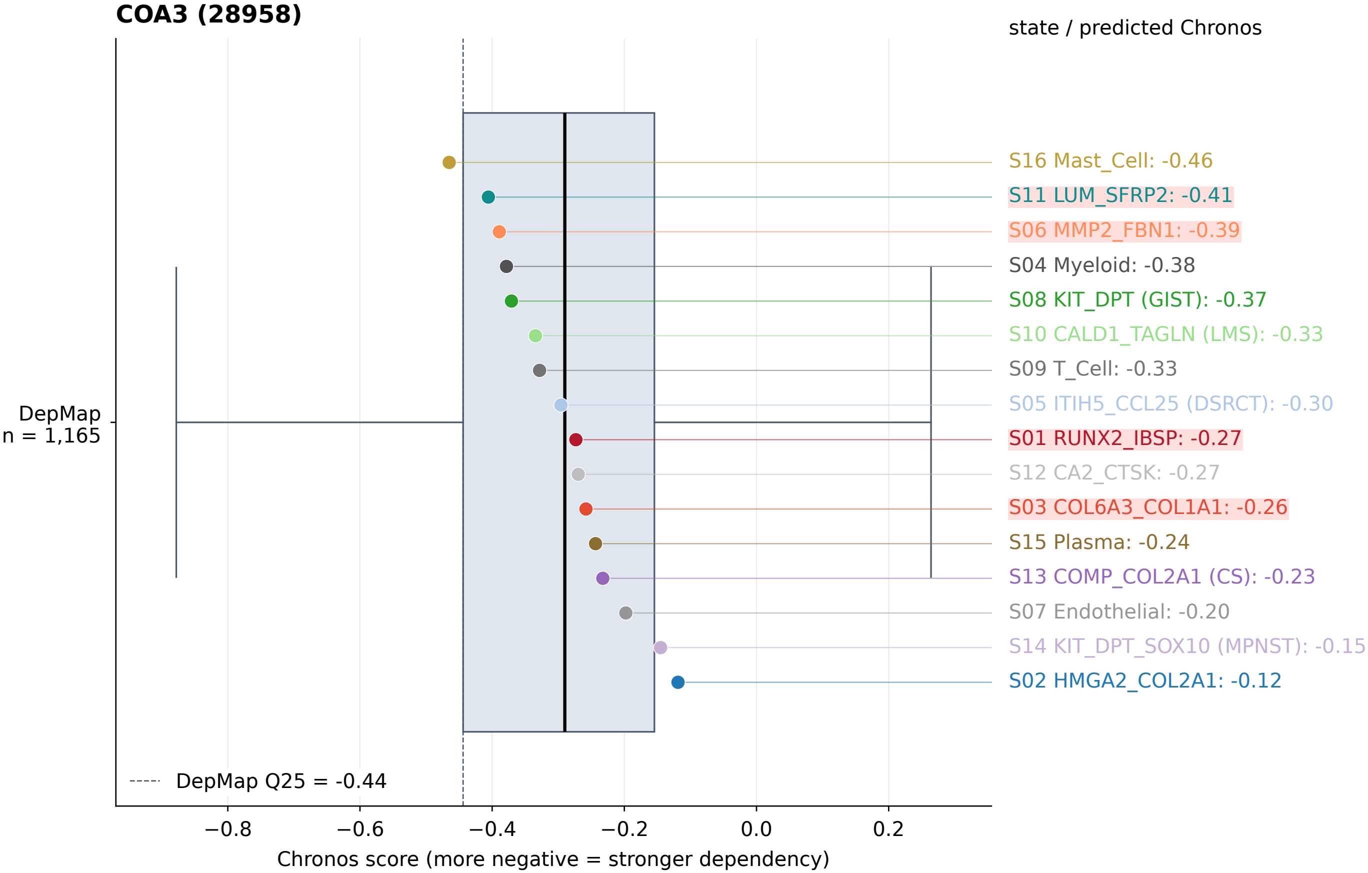

COA3 (28958)
state / predicted Chronos
S16 Mast_Cell: -0.46
S11 LUM_SFRP2: -0.41
S06 MMP2_FBN1: -0.39
S04 Myeloid: -0.38
S08 KIT_DPT (GIST): -0.37
S10 CALD1_TAGLN (LMS): -0.33
S09 T_Cell: -0.33
S05 ITIH5_CCL25 (DSRCT): -0.30
S01 RUNX2_IBSP: -0.27
S12 CA2_CTSK: -0.27
S03 COL6A3_COL1A1: -0.26
S15 Plasma: -0.24
S13 COMP_COL2A1 (CS): -0.23
S07 Endothelial: -0.20
S14 KIT_DPT_SOX10 (MPNST): -0.15
S02 HMGA2_COL2A1: -0.12
DepMap
n = 1,165
DepMap Q25 = -0.44
−0.8
−0.6
−0.4
−0.2
0.0
0.2
Chronos score (more negative = stronger dependency)

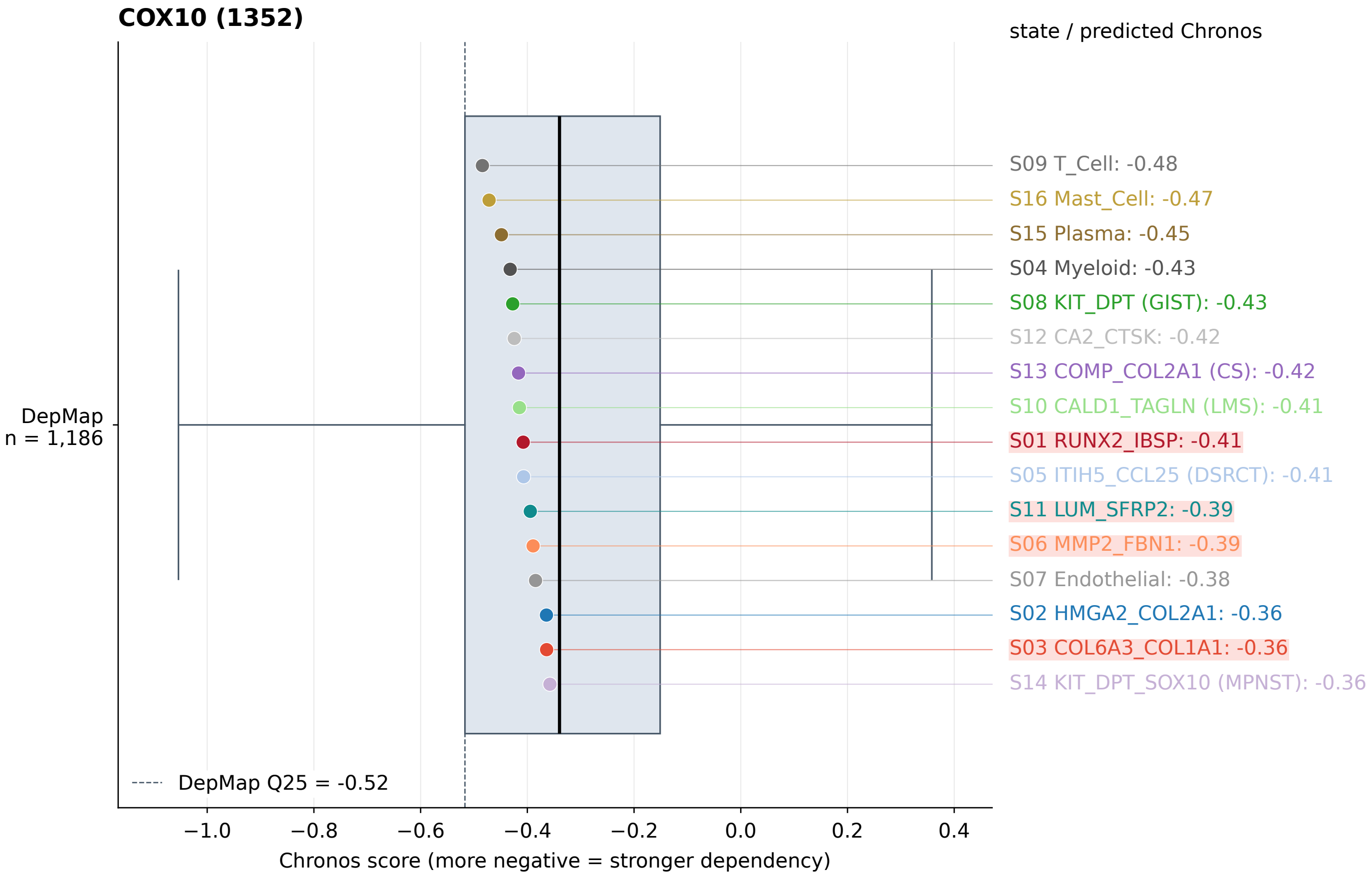

COX10 (1352)
state / predicted Chronos
S09 T_Cell: -0.48
S16 Mast_Cell: -0.47
S15 Plasma: -0.45
S04 Myeloid: -0.43
S08 KIT_DPT (GIST): -0.43
S12 CA2_CTSK: -0.42
S13 COMP_COL2A1 (CS): -0.42
S10 CALD1_TAGLN (LMS): -0.41
S01 RUNX2_IBSP: -0.41
S05 ITIH5_CCL25 (DSRCT): -0.41
S11 LUM_SFRP2: -0.39
S06 MMP2_FBN1: -0.39
S07 Endothelial: -0.38
S02 HMGA2_COL2A1: -0.36
S03 COL6A3_COL1A1: -0.36
S14 KIT_DPT_SOX10 (MPNST): -0.36
DepMap
n = 1,186
DepMap Q25 = -0.52
−1.0 −0.8 −0.6 −0.4 −0.2 0.0 0.2 0.4
Chronos score (more negative = stronger dependency)

### COX15 (1355)

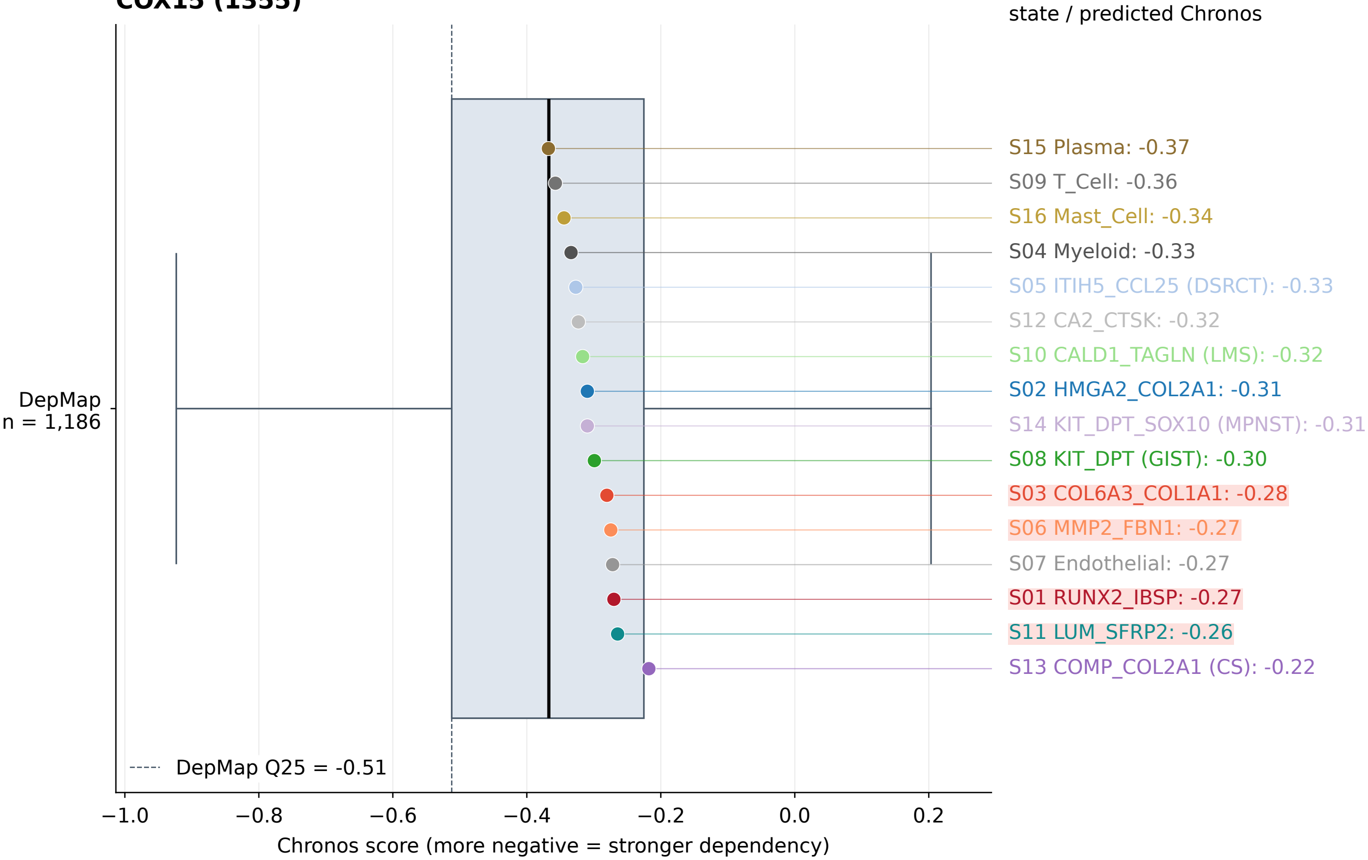

state / predicted Chronos
S15 Plasma: -0.37
S09 T_Cell: -0.36
S16 Mast_Cell: -0.34
S04 Myeloid: -0.33
S05 ITIH5_CCL25 (DSRCT): -0.33
S12 CA2_CTSK: -0.32
S10 CALD1_TAGLN (LMS): -0.32
S02 HMGA2_COL2A1: -0.31
S14 KIT_DPT_SOX10 (MPNST): -0.31
S08 KIT_DPT (GIST): -0.30
S03 COL6A3_COL1A1: -0.28
S06 MMP2_FBN1: -0.27
S07 Endothelial: -0.27
S01 RUNX2_IBSP: -0.27
S11 LUM_SFRP2: -0.26
S13 COMP_COL2A1 (CS): -0.22
DepMap
n = 1,186
DepMap Q25 = -0.51
−1.0
−0.8
−0.6
−0.4
−0.2
0.0
0.2
Chronos score (more negative = stronger dependency)

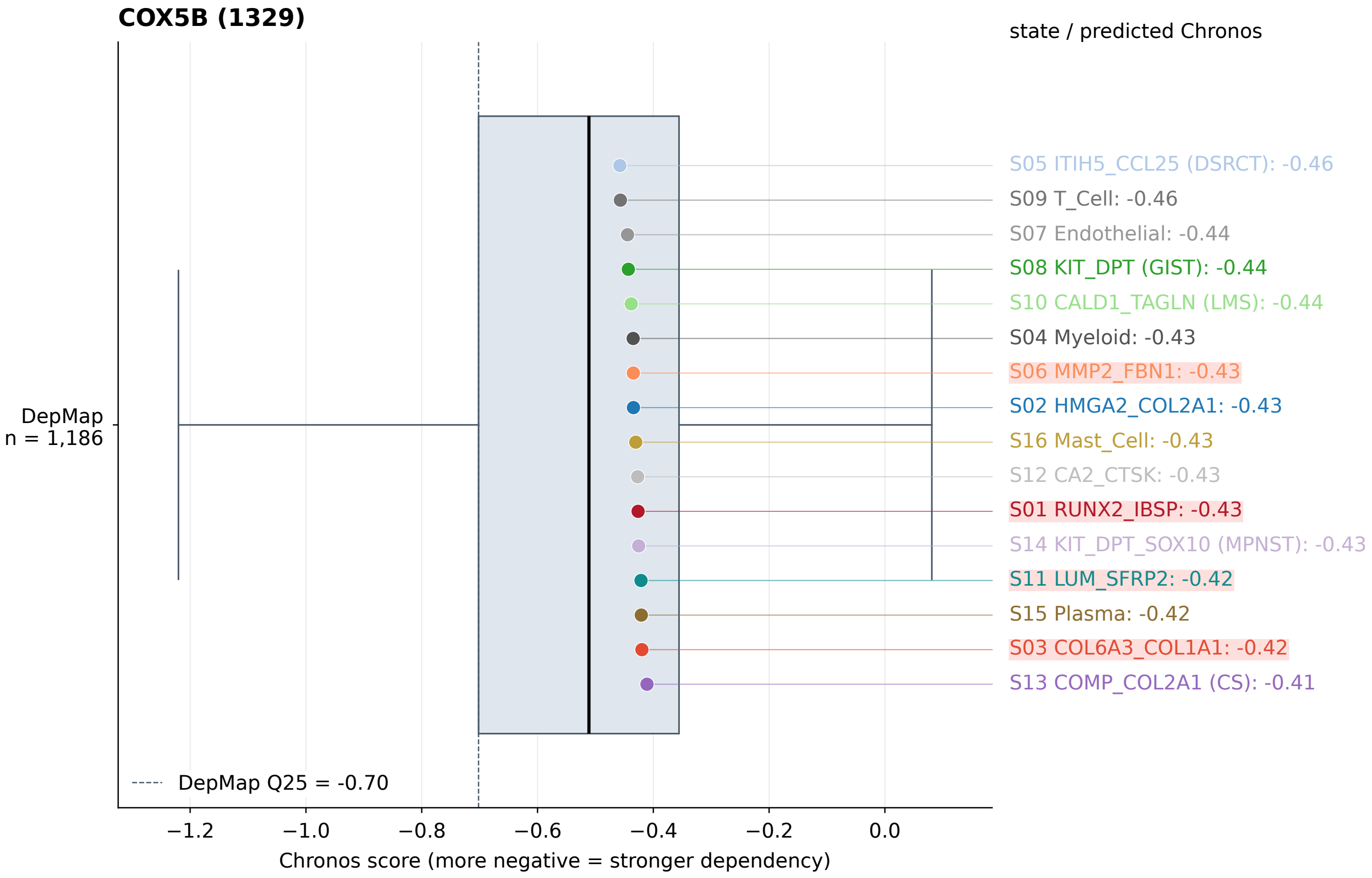

COX5B (1329)
state / predicted Chronos
S05 ITIH5_CCL25 (DSRCT): -0.46
S09 T_Cell: -0.46
S07 Endothelial: -0.44
S08 KIT_DPT (GIST): -0.44
S10 CALD1_TAGLN (LMS): -0.44
S04 Myeloid: -0.43
S06 MMP2_FBN1: -0.43
S02 HMGA2_COL2A1: -0.43
S16 Mast_Cell: -0.43
S12 CA2_CTSK: -0.43
S01 RUNX2_IBSP: -0.43
S14 KIT_DPT_SOX10 (MPNST): -0.43
S11 LUM_SFRP2: -0.42
S15 Plasma: -0.42
S03 COL6A3_COL1A1: -0.42
S13 COMP_COL2A1 (CS): -0.41
DepMap
n = 1,186
DepMap Q25 = -0.70
−1.2 −1.0 −0.8 −0.6 −0.4 −0.2 0.0
Chronos score (more negative = stronger dependency)

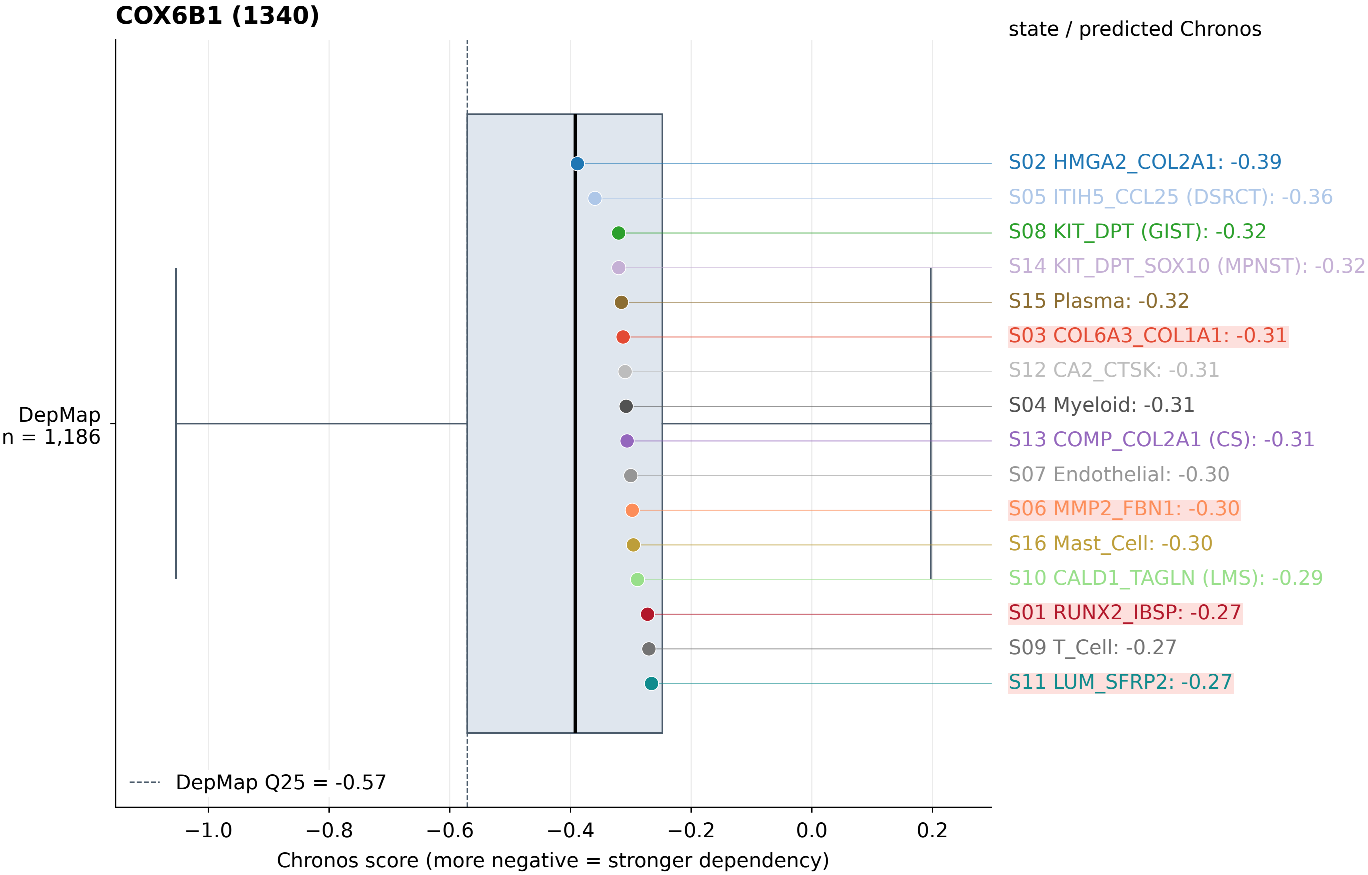

COX6B1 (1340)
state / predicted Chronos
S02 HMGA2_COL2A1: -0.39
S05 ITIH5_CCL25 (DSRCT): -0.36
S08 KIT_DPT (GIST): -0.32
S14 KIT_DPT_SOX10 (MPNST): -0.32
S15 Plasma: -0.32
S03 COL6A3_COL1A1: -0.31
S12 CA2_CTSK: -0.31
S04 Myeloid: -0.31
S13 COMP_COL2A1 (CS): -0.31
S07 Endothelial: -0.30
S06 MMP2_FBN1: -0.30
S16 Mast_Cell: -0.30
S10 CALD1_TAGLN (LMS): -0.29
S01 RUNX2_IBSP: -0.27
S09 T_Cell: -0.27
S11 LUM_SFRP2: -0.27
DepMap
n = 1,186
DepMap Q25 = -0.57
−1.0
−0.8
−0.6
−0.4
−0.2
0.0
0.2
Chronos score (more negative = stronger dependency)

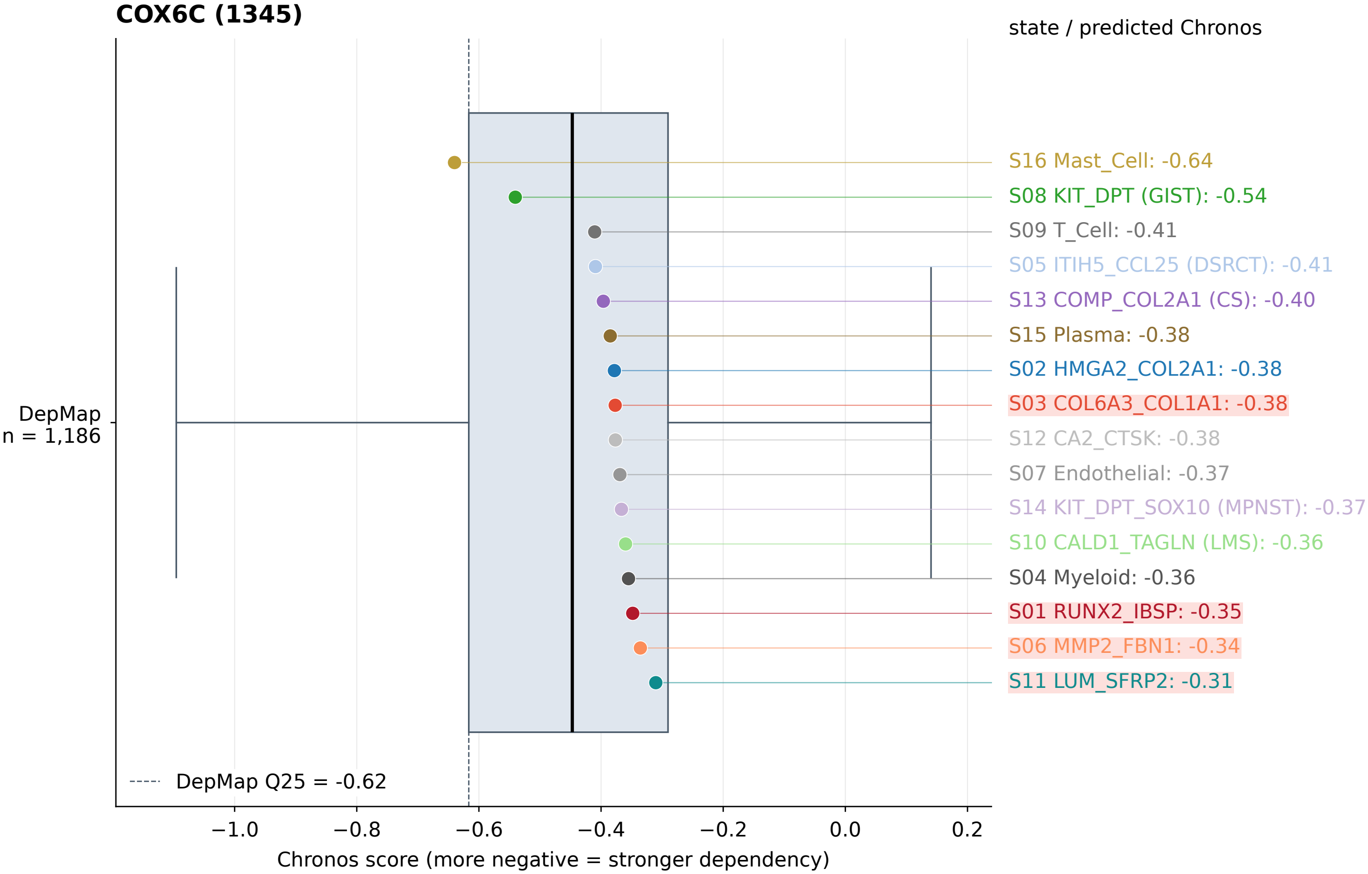

COX6C (1345)
state / predicted Chronos
S16 Mast_Cell: -0.64
S08 KIT_DPT (GIST): -0.54
S09 T_Cell: -0.41
S05 ITIH5_CCL25 (DSRCT): -0.41
S13 COMP_COL2A1 (CS): -0.40
S15 Plasma: -0.38
S02 HMGA2_COL2A1: -0.38
S03 COL6A3_COL1A1: -0.38
S12 CA2_CTSK: -0.38
S07 Endothelial: -0.37
S14 KIT_DPT_SOX10 (MPNST): -0.37
S10 CALD1_TAGLN (LMS): -0.36
S04 Myeloid: -0.36
S01 RUNX2_IBSP: -0.35
S06 MMP2_FBN1: -0.34
S11 LUM_SFRP2: -0.31
DepMap
n = 1,186
DepMap Q25 = -0.62
−1.0
−0.8
−0.6
−0.4
−0.2
0.0
0.2
Chronos score (more negative = stronger dependency)

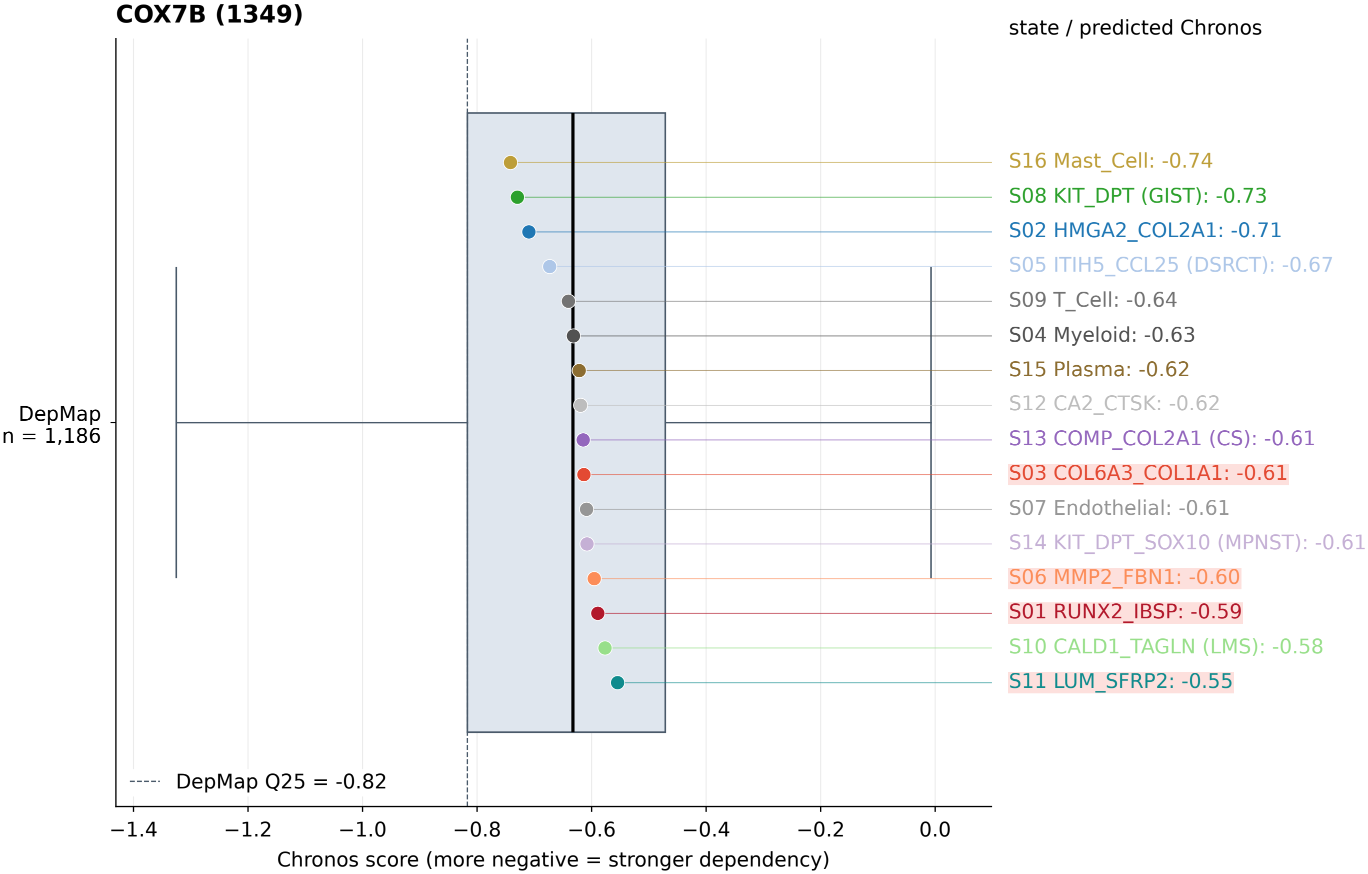

COX7B (1349)
state / predicted Chronos
S16 Mast_Cell: -0.74
S08 KIT_DPT (GIST): -0.73
S02 HMGA2_COL2A1: -0.71
S05 ITIH5_CCL25 (DSRCT): -0.67
S09 T_Cell: -0.64
S04 Myeloid: -0.63
S15 Plasma: -0.62
S12 CA2_CTSK: -0.62
S13 COMP_COL2A1 (CS): -0.61
S03 COL6A3_COL1A1: -0.61
S07 Endothelial: -0.61
S14 KIT_DPT_SOX10 (MPNST): -0.61
S06 MMP2_FBN1: -0.60
S01 RUNX2_IBSP: -0.59
S10 CALD1_TAGLN (LMS): -0.58
S11 LUM_SFRP2: -0.55
DepMap
n = 1,186
DepMap Q25 = -0.82
−1.4 −1.2 −1.0 −0.8 −0.6 −0.4 −0.2 0.0
Chronos score (more negative = stronger dependency)

### CRTC2 (200186)

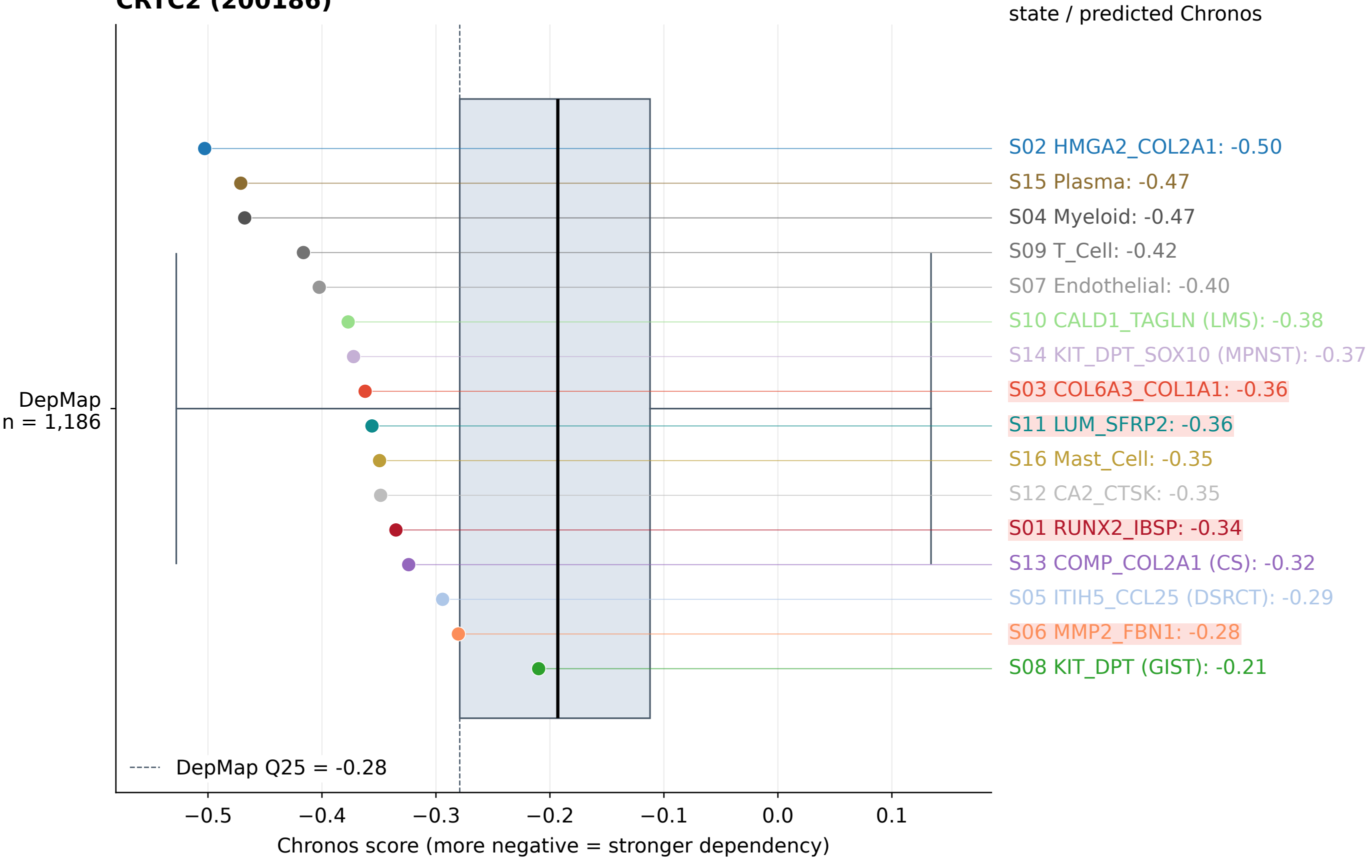

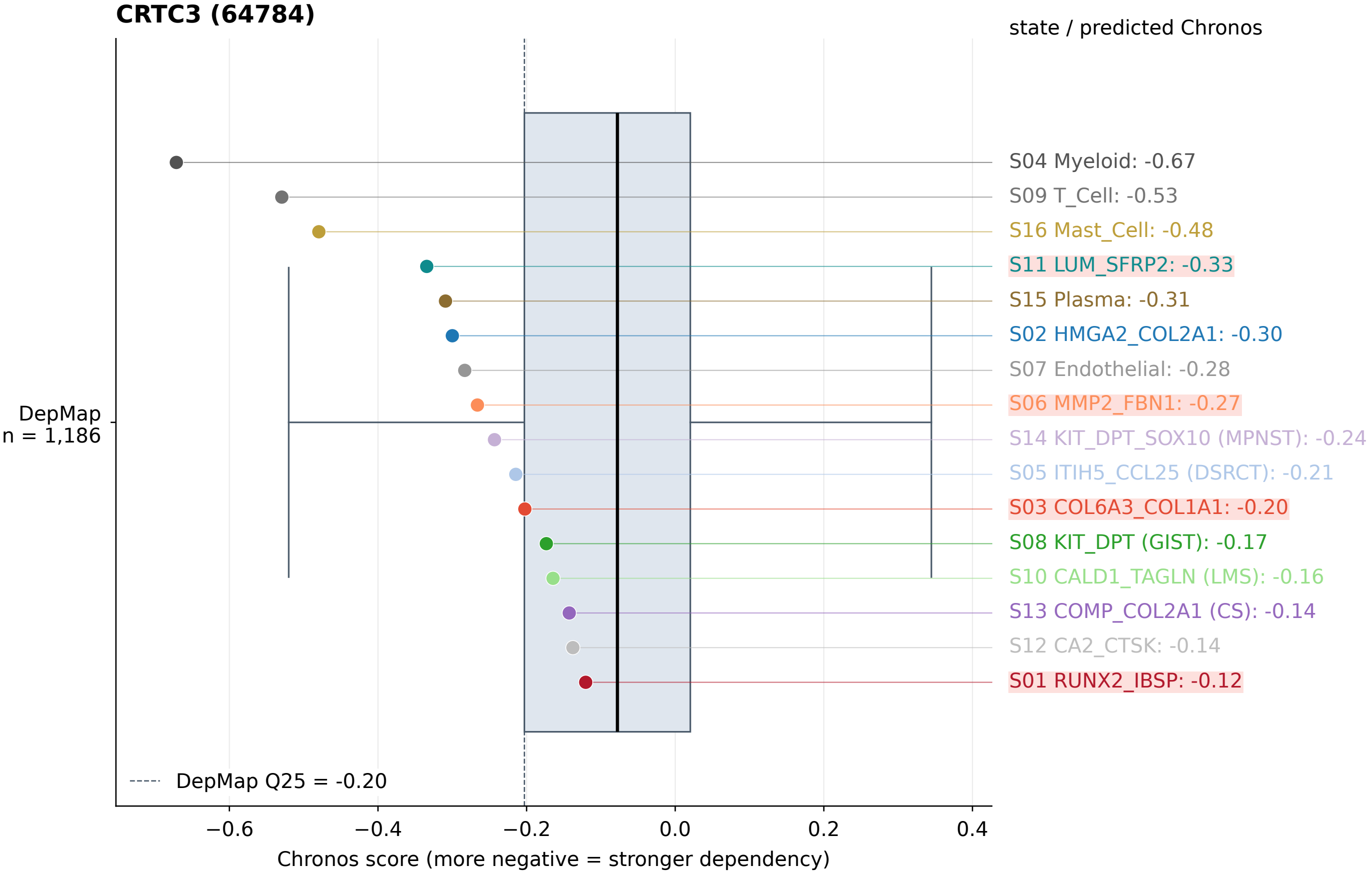

CRTC3 (64784)
state / predicted Chronos
S04 Myeloid: -0.67
S09 T_Cell: -0.53
S16 Mast_Cell: -0.48
S11 LUM_SFRP2: -0.33
S15 Plasma: -0.31
S02 HMGA2_COL2A1: -0.30
S07 Endothelial: -0.28
S06 MMP2_FBN1: -0.27
S14 KIT_DPT_SOX10 (MPNST): -0.24
S05 ITIH5_CCL25 (DSRCT): -0.21
S03 COL6A3_COL1A1: -0.20
S08 KIT_DPT (GIST): -0.17
S10 CALD1_TAGLN (LMS): -0.16
S13 COMP_COL2A1 (CS): -0.14
S12 CA2_CTSK: -0.14
S01 RUNX2_IBSP: -0.12
DepMap
n = 1,186
DepMap Q25 = -0.20
−0.6
−0.4
−0.2
0.0
0.2
0.4
Chronos score (more negative = stronger dependency)

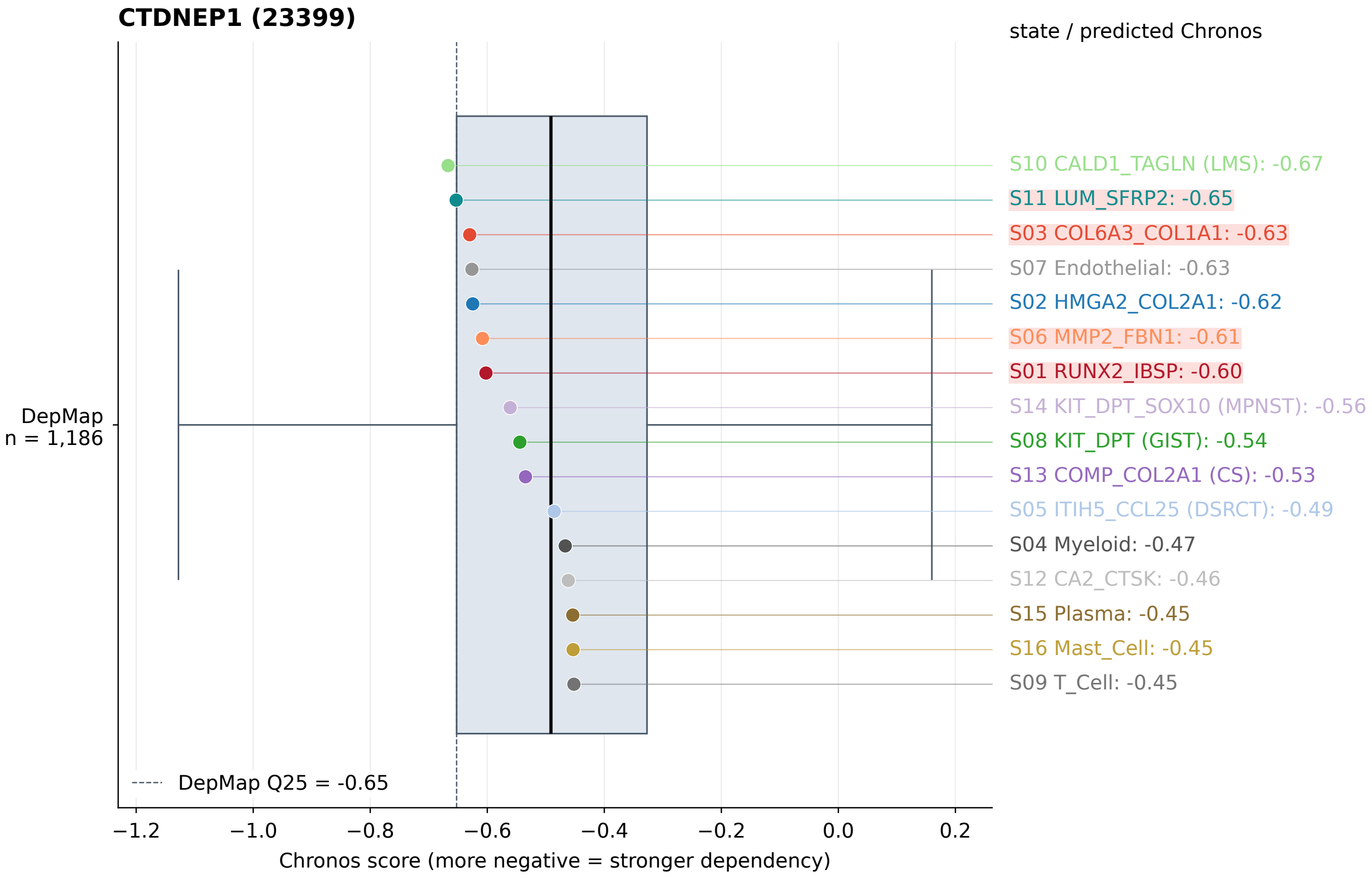

CTDNEP1 (23399)
state / predicted Chronos
S10 CALD1_TAGLN (LMS): -0.67
S11 LUM_SFRP2: -0.65
S03 COL6A3_COL1A1: -0.63
S07 Endothelial: -0.63
S02 HMGA2_COL2A1: -0.62
S06 MMP2_FBN1: -0.61
S01 RUNX2_IBSP: -0.60
S14 KIT_DPT_SOX10 (MPNST): -0.56
S08 KIT_DPT (GIST): -0.54
S13 COMP_COL2A1 (CS): -0.53
S05 ITIH5_CCL25 (DSRCT): -0.49
S04 Myeloid: -0.47
S12 CA2_CTSK: -0.46
S15 Plasma: -0.45
S16 Mast_Cell: -0.45
S09 T_Cell: -0.45
DepMap
n = 1,186
DepMap Q25 = -0.65
−1.2 −1.0 −0.8 −0.6 −0.4 −0.2 0.0 0.2
Chronos score (more negative = stronger dependency)

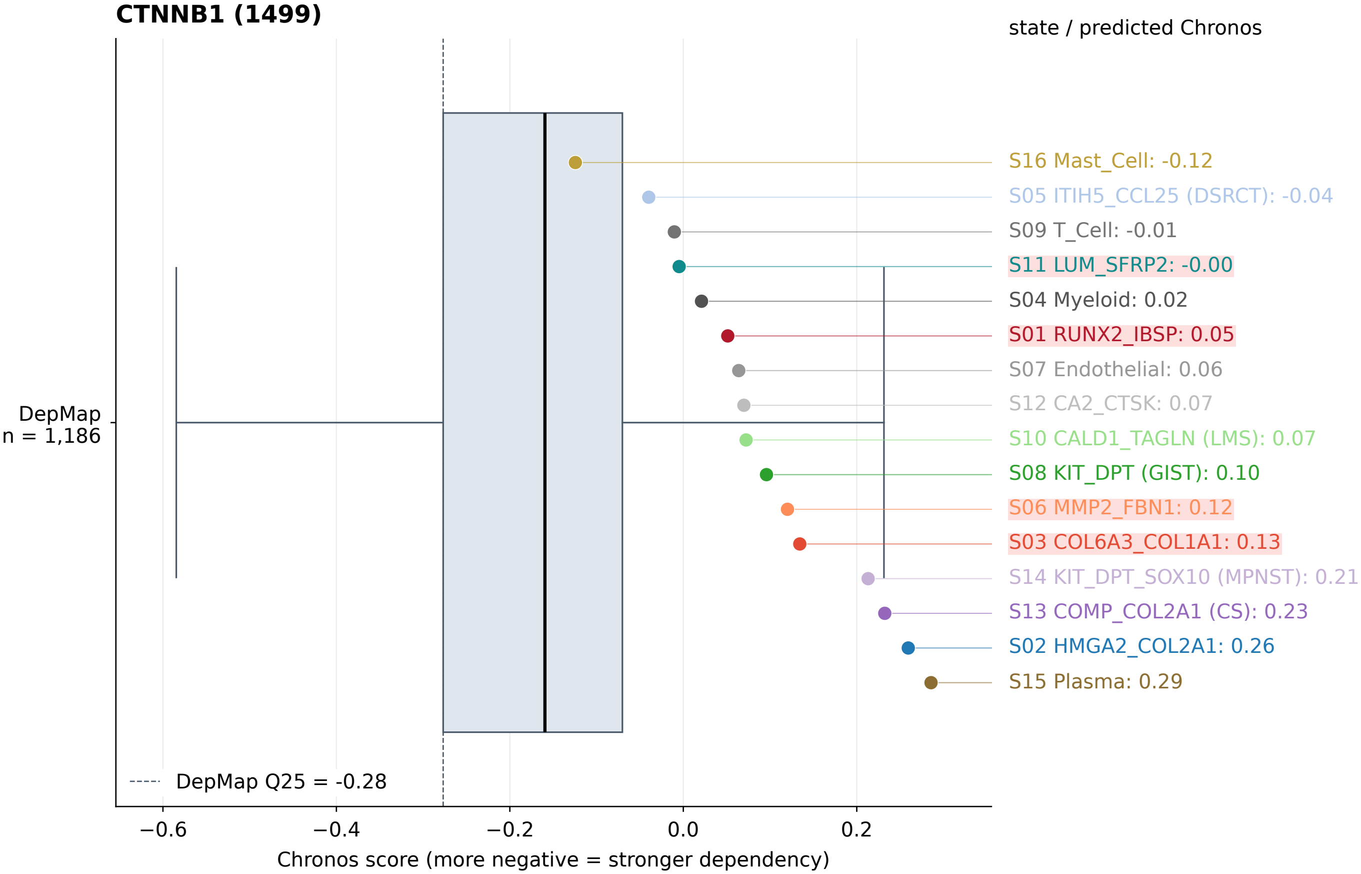

CTNNB1 (1499)
state / predicted Chronos
DepMap
n = 1,186
S16 Mast_Cell: -0.12
S05 ITIH5_CCL25 (DSRCT): -0.04
S09 T_Cell: -0.01
S11 LUM_SFRP2: -0.00
S04 Myeloid: 0.02
S01 RUNX2_IBSP: 0.05
S07 Endothelial: 0.06
S12 CA2_CTSK: 0.07
S10 CALD1_TAGLN (LMS): 0.07
S08 KIT_DPT (GIST): 0.10
S06 MMP2_FBN1: 0.12
S03 COL6A3_COL1A1: 0.13
S14 KIT_DPT_SOX10 (MPNST): 0.21
S13 COMP_COL2A1 (CS): 0.23
S02 HMGA2_COL2A1: 0.26
S15 Plasma: 0.29
DepMap Q25 = -0.28
−0.6
−0.4
−0.2
0.0
0.2
Chronos score (more negative = stronger dependency)

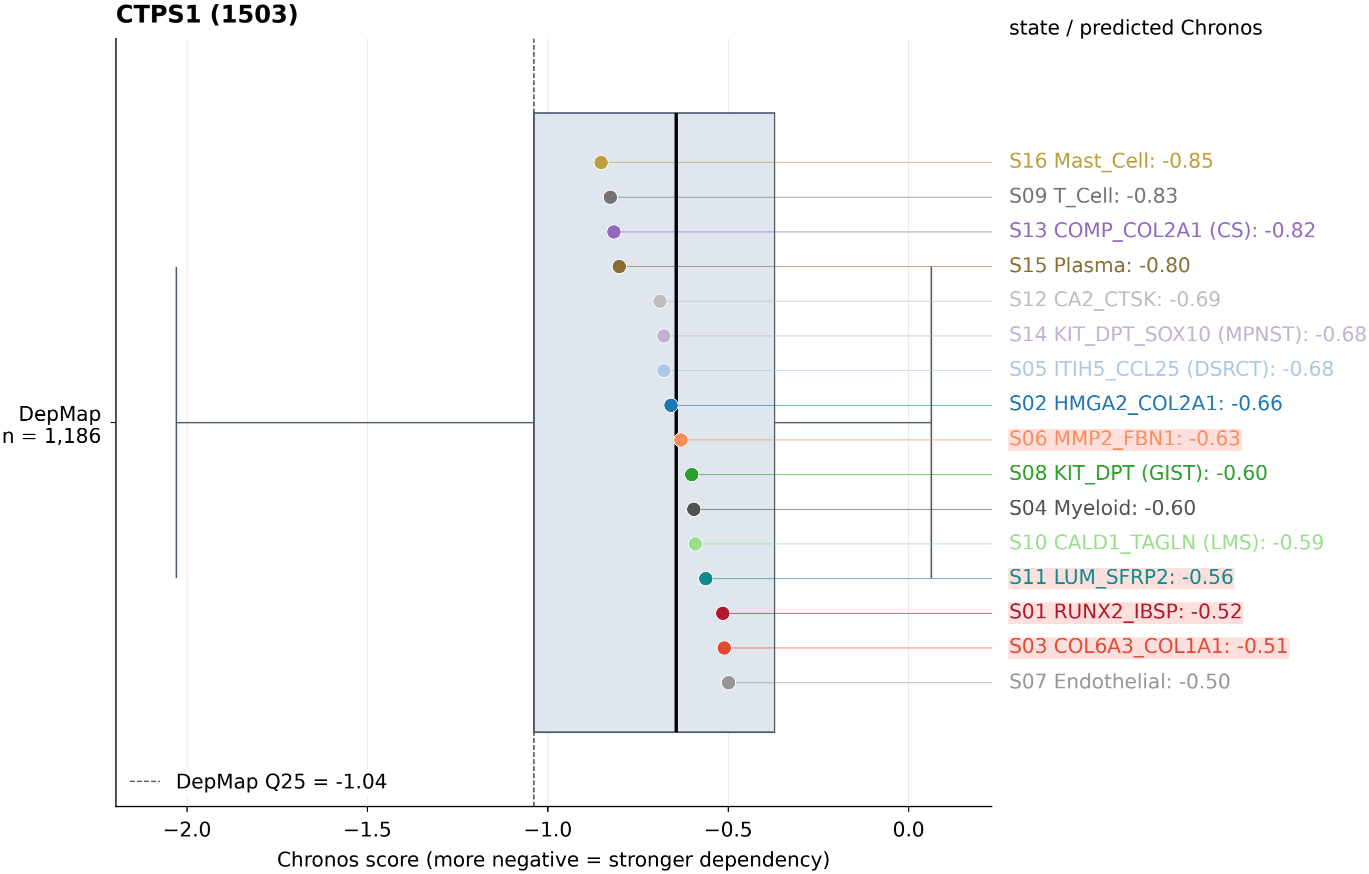

CTPS1 (1503)
state / predicted Chronos
S16 Mast_Cell: -0.85
S09 T_Cell: -0.83
S13 COMP_COL2A1 (CS): -0.82
S15 Plasma: -0.80
S12 CA2_CTSK: -0.69
S14 KIT_DPT_SOX10 (MPNST): -0.68
S05 ITIH5_CCL25 (DSRCT): -0.68
S02 HMGA2_COL2A1: -0.66
S06 MMP2_FBN1: -0.63
S08 KIT_DPT (GIST): -0.60
S04 Myeloid: -0.60
S10 CALD1_TAGLN (LMS): -0.59
S11 LUM_SFRP2: -0.56
S01 RUNX2_IBSP: -0.52
S03 COL6A3_COL1A1: -0.51
S07 Endothelial: -0.50
DepMap
n = 1,186
DepMap Q25 = -1.04
−2.0
−1.5
−1.0
−0.5
0.0
Chronos score (more negative = stronger dependency)

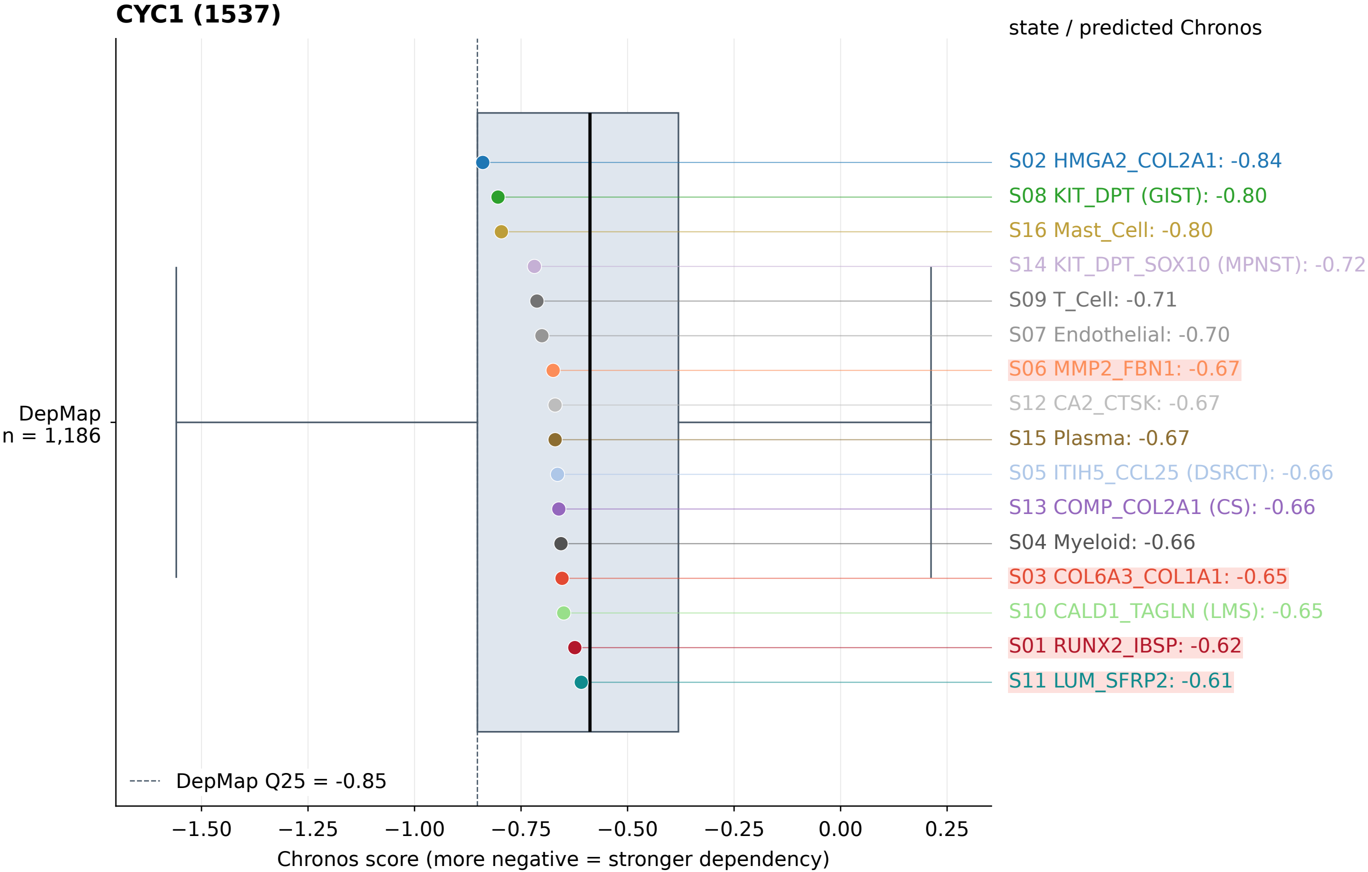

CYC1 (1537)
state / predicted Chronos
S02 HMGA2_COL2A1: -0.84
S08 KIT_DPT (GIST): -0.80
S16 Mast_Cell: -0.80
S14 KIT_DPT_SOX10 (MPNST): -0.72
S09 T_Cell: -0.71
S07 Endothelial: -0.70
S06 MMP2_FBN1: -0.67
S12 CA2_CTSK: -0.67
S15 Plasma: -0.67
S05 ITIH5_CCL25 (DSRCT): -0.66
S13 COMP_COL2A1 (CS): -0.66
S04 Myeloid: -0.66
S03 COL6A3_COL1A1: -0.65
S10 CALD1_TAGLN (LMS): -0.65
S01 RUNX2_IBSP: -0.62
S11 LUM_SFRP2: -0.61
DepMap
n = 1,186
DepMap Q25 = -0.85
−1.50 −1.25 −1.00 −0.75 −0.50 −0.25 0.00 0.25
Chronos score (more negative = stronger dependency)

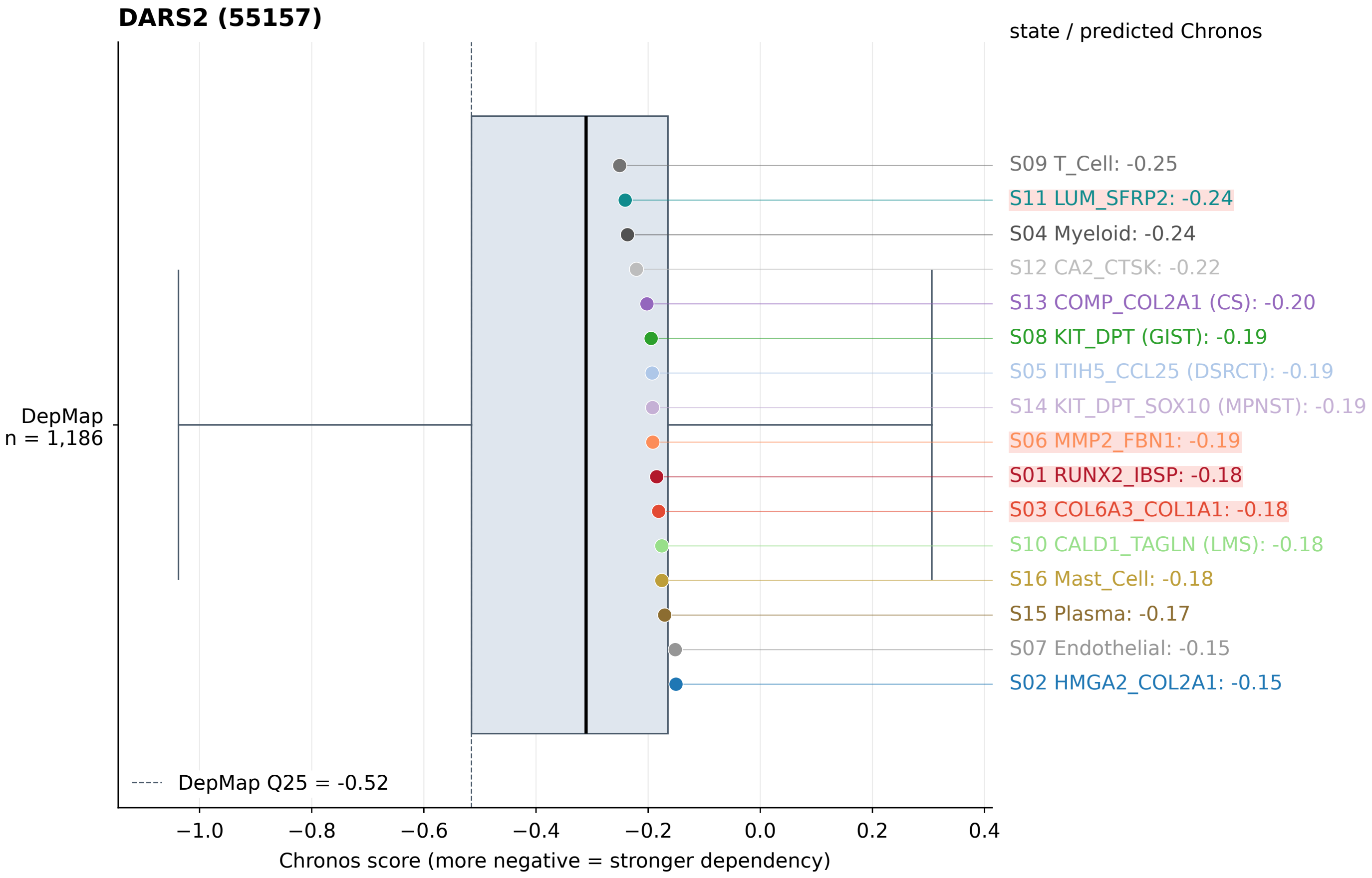

DARS2 (55157)
state / predicted Chronos
S09 T_Cell: -0.25
S11 LUM_SFRP2: -0.24
S04 Myeloid: -0.24
S12 CA2_CTSK: -0.22
S13 COMP_COL2A1 (CS): -0.20
S08 KIT_DPT (GIST): -0.19
S05 ITIH5_CCL25 (DSRCT): -0.19
S14 KIT_DPT_SOX10 (MPNST): -0.19
S06 MMP2_FBN1: -0.19
S01 RUNX2_IBSP: -0.18
S03 COL6A3_COL1A1: -0.18
S10 CALD1_TAGLN (LMS): -0.18
S16 Mast_Cell: -0.18
S15 Plasma: -0.17
S07 Endothelial: -0.15
S02 HMGA2_COL2A1: -0.15
DepMap
n = 1,186
DepMap Q25 = -0.52
−1.0
−0.8
−0.6
−0.4
−0.2
0.0
0.2
0.4
Chronos score (more negative = stronger dependency)

### DCLRE1B (64858)

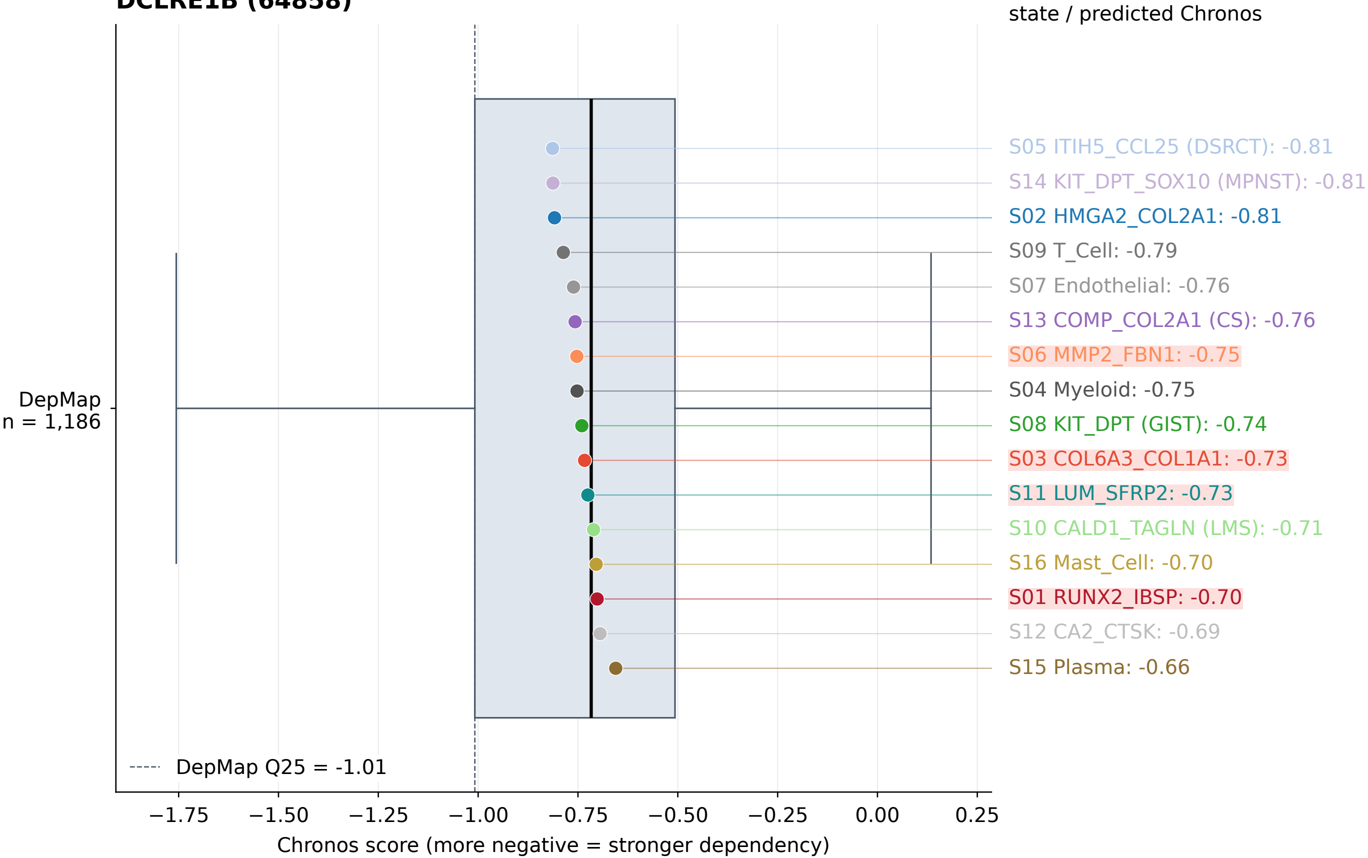

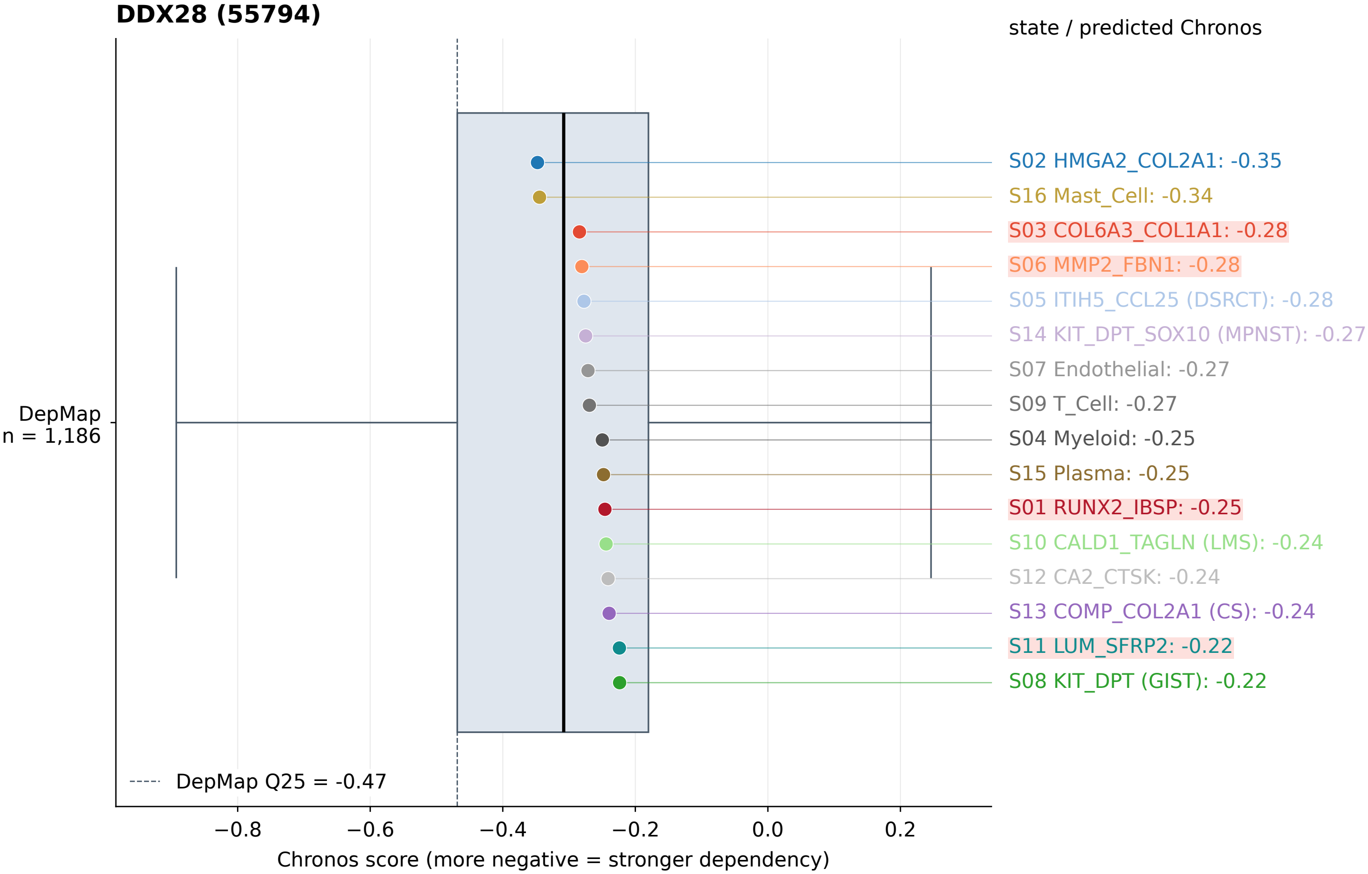

DDX28 (55794)
state / predicted Chronos
S02 HMGA2_COL2A1: -0.35
S16 Mast_Cell: -0.34
S03 COL6A3_COL1A1: -0.28
S06 MMP2_FBN1: -0.28
S05 ITIH5_CCL25 (DSRCT): -0.28
S14 KIT_DPT_SOX10 (MPNST): -0.27
S07 Endothelial: -0.27
S09 T_Cell: -0.27
S04 Myeloid: -0.25
S15 Plasma: -0.25
S01 RUNX2_IBSP: -0.25
S10 CALD1_TAGLN (LMS): -0.24
S12 CA2_CTSK: -0.24
S13 COMP_COL2A1 (CS): -0.24
S11 LUM_SFRP2: -0.22
S08 KIT_DPT (GIST): -0.22
DepMap
n = 1,186
DepMap Q25 = -0.47
−0.8
−0.6
−0.4
−0.2
0.0
0.2
Chronos score (more negative = stronger dependency)

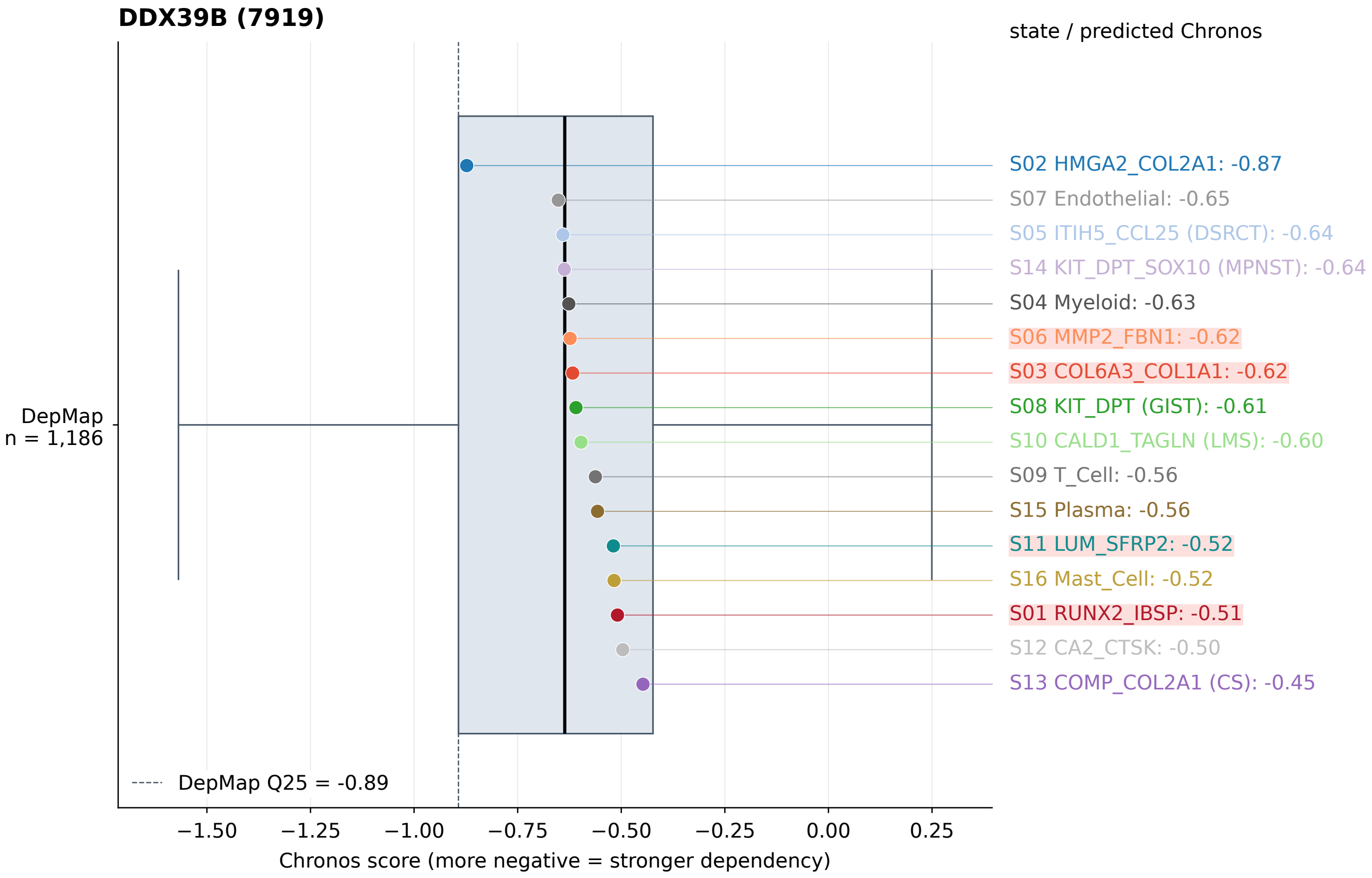

DDX39B (7919)
state / predicted Chronos
S02 HMGA2_COL2A1: -0.87
S07 Endothelial: -0.65
S05 ITIH5_CCL25 (DSRCT): -0.64
S14 KIT_DPT_SOX10 (MPNST): -0.64
S04 Myeloid: -0.63
S06 MMP2_FBN1: -0.62
S03 COL6A3_COL1A1: -0.62
S08 KIT_DPT (GIST): -0.61
S10 CALD1_TAGLN (LMS): -0.60
S09 T_Cell: -0.56
S15 Plasma: -0.56
S11 LUM_SFRP2: -0.52
S16 Mast_Cell: -0.52
S01 RUNX2_IBSP: -0.51
S12 CA2_CTSK: -0.50
S13 COMP_COL2A1 (CS): -0.45
DepMap
n = 1,186
DepMap Q25 = -0.89
−1.50 −1.25 −1.00 −0.75 −0.50 −0.25 0.00 0.25
Chronos score (more negative = stronger dependency)

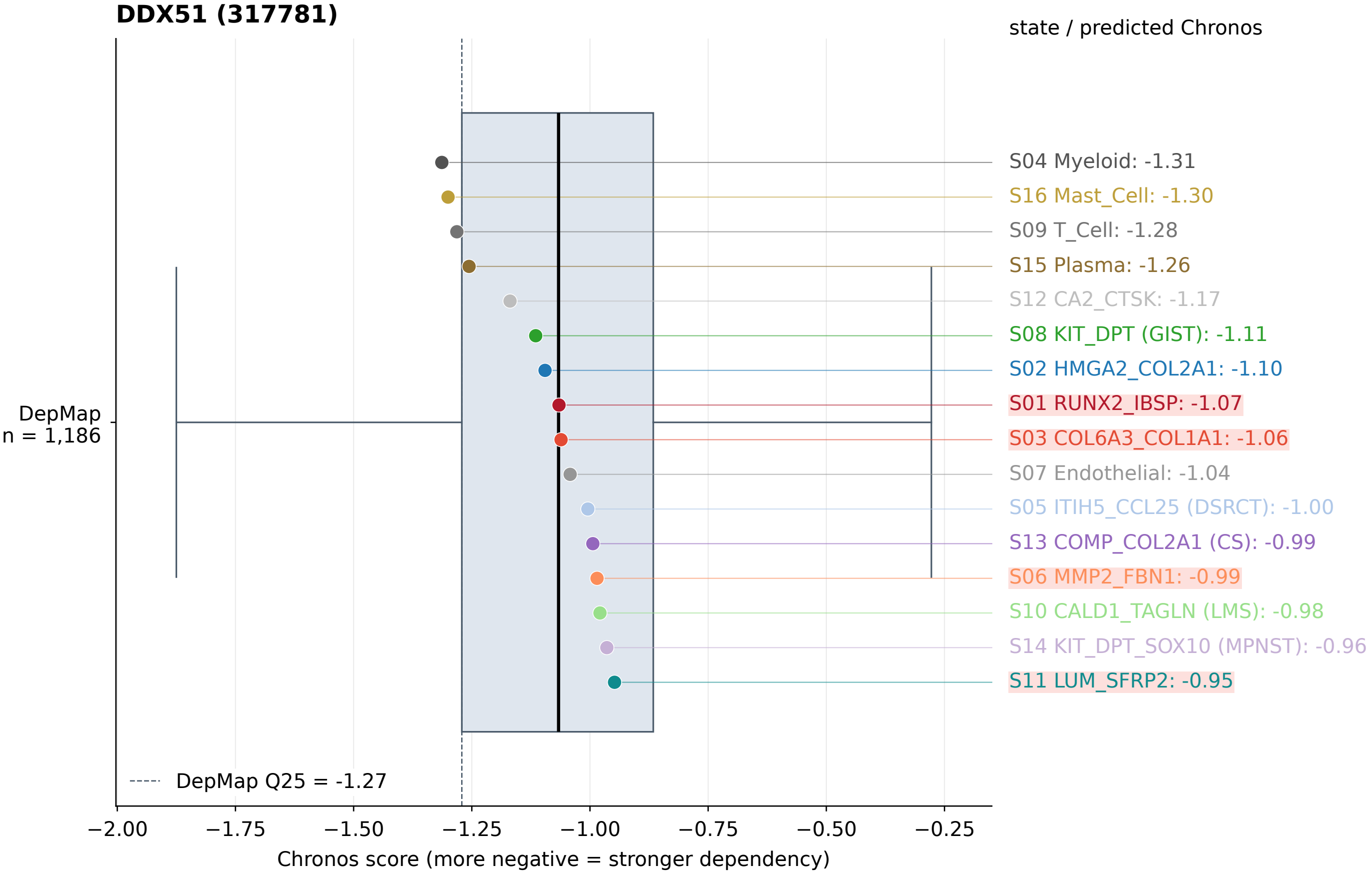

DDX51 (317781)
state / predicted Chronos
S04 Myeloid: -1.31
S16 Mast_Cell: -1.30
S09 T_Cell: -1.28
S15 Plasma: -1.26
S12 CA2_CTSK: -1.17
S08 KIT_DPT (GIST): -1.11
S02 HMGA2_COL2A1: -1.10
S01 RUNX2_IBSP: -1.07
S03 COL6A3_COL1A1: -1.06
S07 Endothelial: -1.04
S05 ITIH5_CCL25 (DSRCT): -1.00
S13 COMP_COL2A1 (CS): -0.99
S06 MMP2_FBN1: -0.99
S10 CALD1_TAGLN (LMS): -0.98
S14 KIT_DPT_SOX10 (MPNST): -0.96
S11 LUM_SFRP2: -0.95
DepMap
n = 1,186
DepMap Q25 = -1.27
−2.00 −1.75 −1.50 −1.25 −1.00 −0.75 −0.50 −0.25
Chronos score (more negative = stronger dependency)

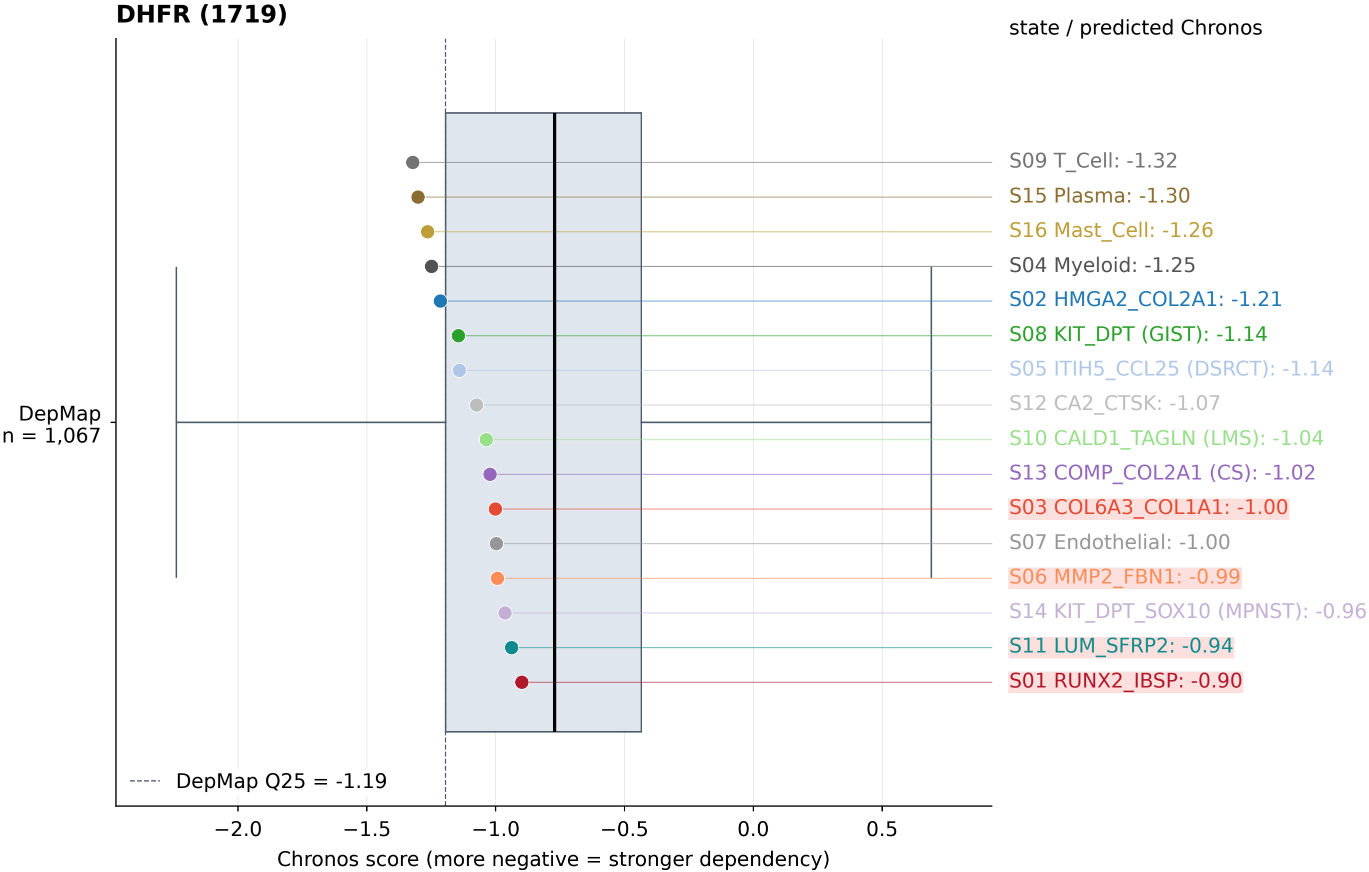

DHFR (1719)
state / predicted Chronos
S09 T_Cell: -1.32
S15 Plasma: -1.30
S16 Mast_Cell: -1.26
S04 Myeloid: -1.25
S02 HMGA2_COL2A1: -1.21
S08 KIT_DPT (GIST): -1.14
S05 ITIH5_CCL25 (DSRCT): -1.14
S12 CA2_CTSK: -1.07
S10 CALD1_TAGLN (LMS): -1.04
S13 COMP_COL2A1 (CS): -1.02
S03 COL6A3_COL1A1: -1.00
S07 Endothelial: -1.00
S06 MMP2_FBN1: -0.99
S14 KIT_DPT_SOX10 (MPNST): -0.96
S11 LUM_SFRP2: -0.94
S01 RUNX2_IBSP: -0.90
DepMap
n = 1,067
DepMap Q25 = -1.19
−2.0
−1.5
−1.0
−0.5
0.0
0.5
Chronos score (more negative = stronger dependency)

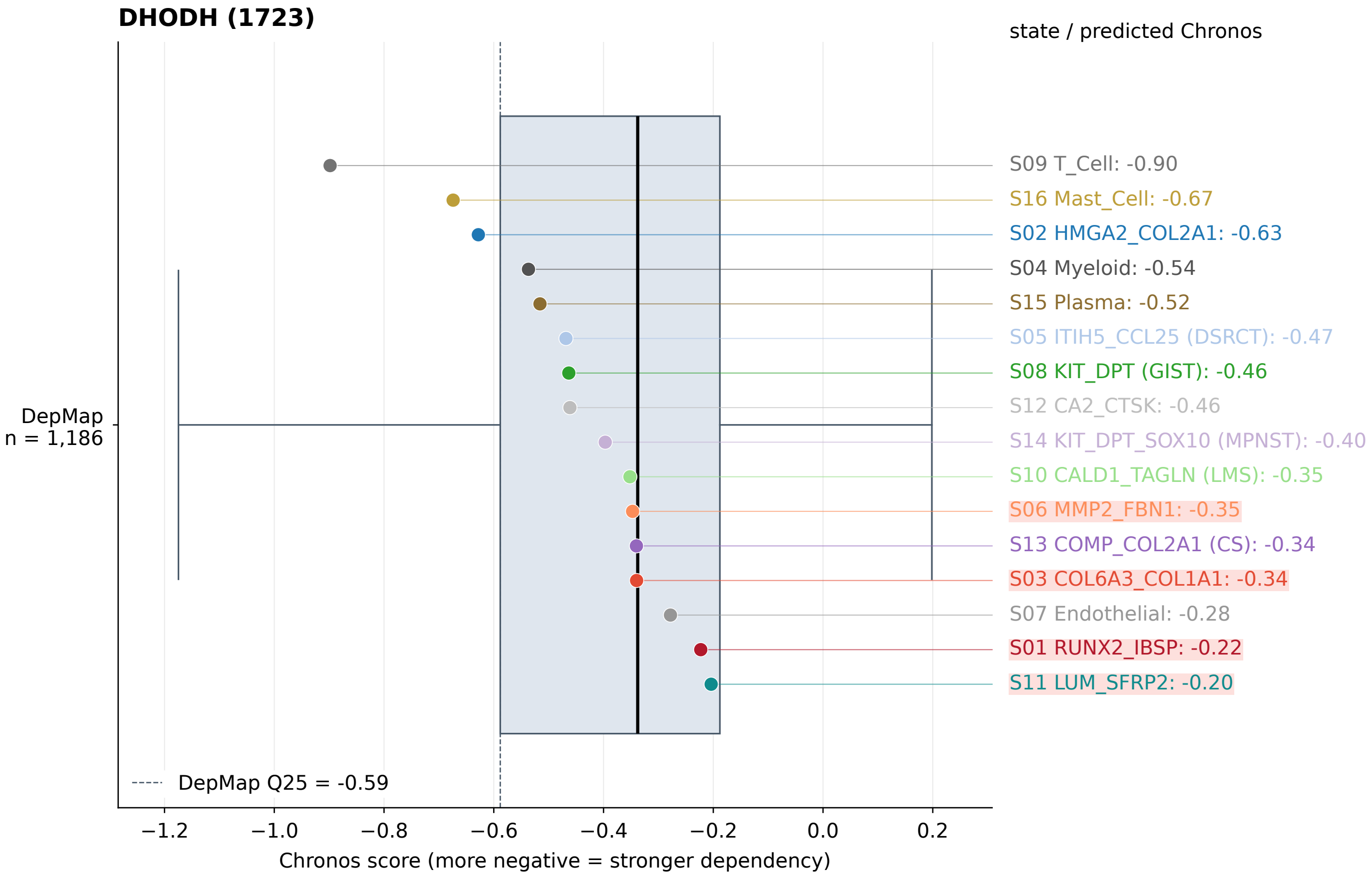

DHODH (1723)
state / predicted Chronos
S09 T_Cell: -0.90
S16 Mast_Cell: -0.67
S02 HMGA2_COL2A1: -0.63
S04 Myeloid: -0.54
S15 Plasma: -0.52
S05 ITIH5_CCL25 (DSRCT): -0.47
S08 KIT_DPT (GIST): -0.46
S12 CA2_CTSK: -0.46
S14 KIT_DPT_SOX10 (MPNST): -0.40
S10 CALD1_TAGLN (LMS): -0.35
S06 MMP2_FBN1: -0.35
S13 COMP_COL2A1 (CS): -0.34
S03 COL6A3_COL1A1: -0.34
S07 Endothelial: -0.28
S01 RUNX2_IBSP: -0.22
S11 LUM_SFRP2: -0.20
DepMap
n = 1,186
DepMap Q25 = -0.59
−1.2 −1.0 −0.8 −0.6 −0.4 −0.2 0.0 0.2
Chronos score (more negative = stronger dependency)

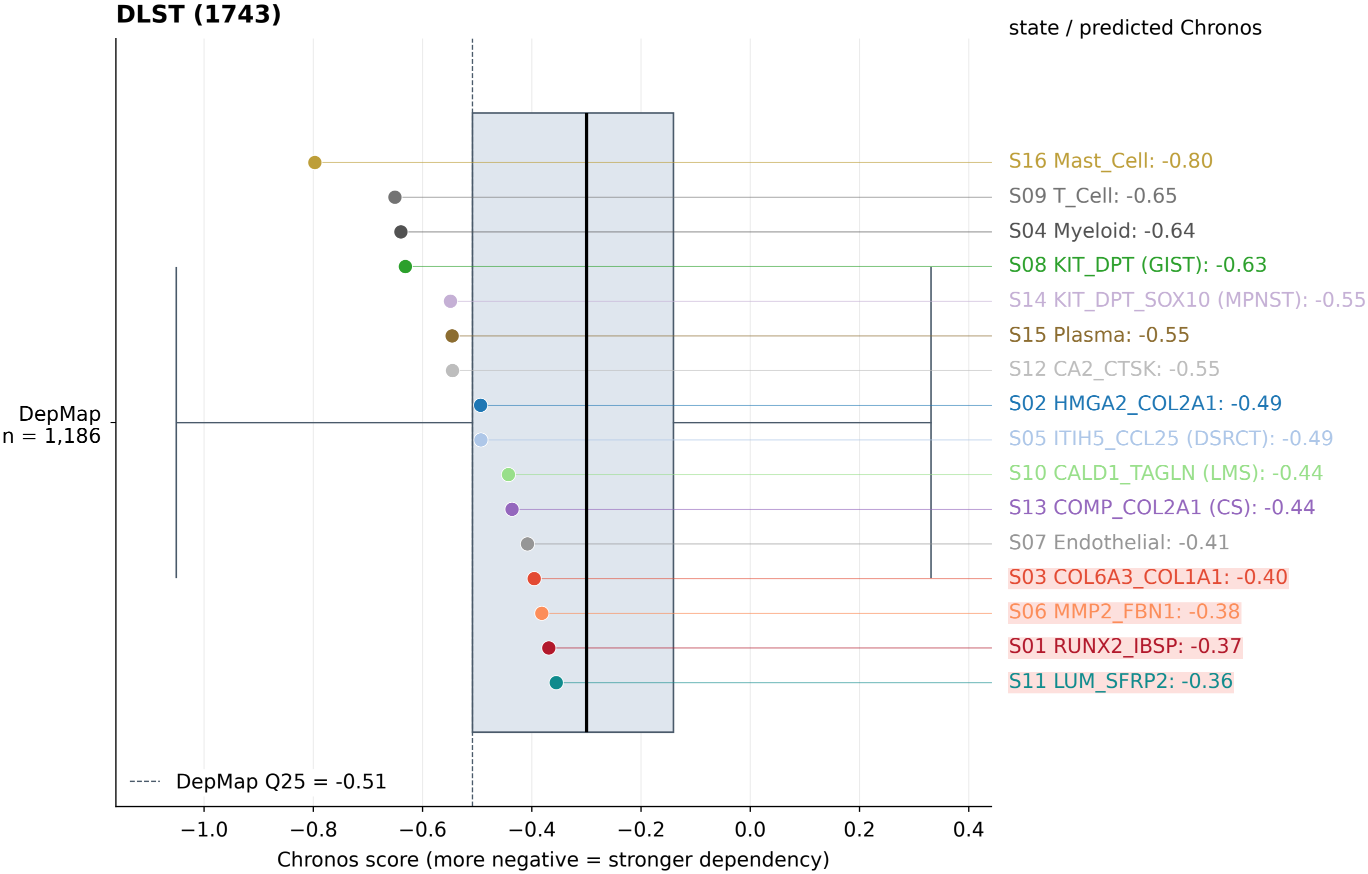

DLST (1743)
state / predicted Chronos
S16 Mast_Cell: -0.80
S09 T_Cell: -0.65
S04 Myeloid: -0.64
S08 KIT_DPT (GIST): -0.63
S14 KIT_DPT_SOX10 (MPNST): -0.55
S15 Plasma: -0.55
S12 CA2_CTSK: -0.55
S02 HMGA2_COL2A1: -0.49
S05 ITIH5_CCL25 (DSRCT): -0.49
S10 CALD1_TAGLN (LMS): -0.44
S13 COMP_COL2A1 (CS): -0.44
S07 Endothelial: -0.41
S03 COL6A3_COL1A1: -0.40
S06 MMP2_FBN1: -0.38
S01 RUNX2_IBSP: -0.37
S11 LUM_SFRP2: -0.36
DepMap
n = 1,186
DepMap Q25 = -0.51
−1.0 −0.8 −0.6 −0.4 −0.2 0.0 0.2 0.4
Chronos score (more negative = stronger dependency)

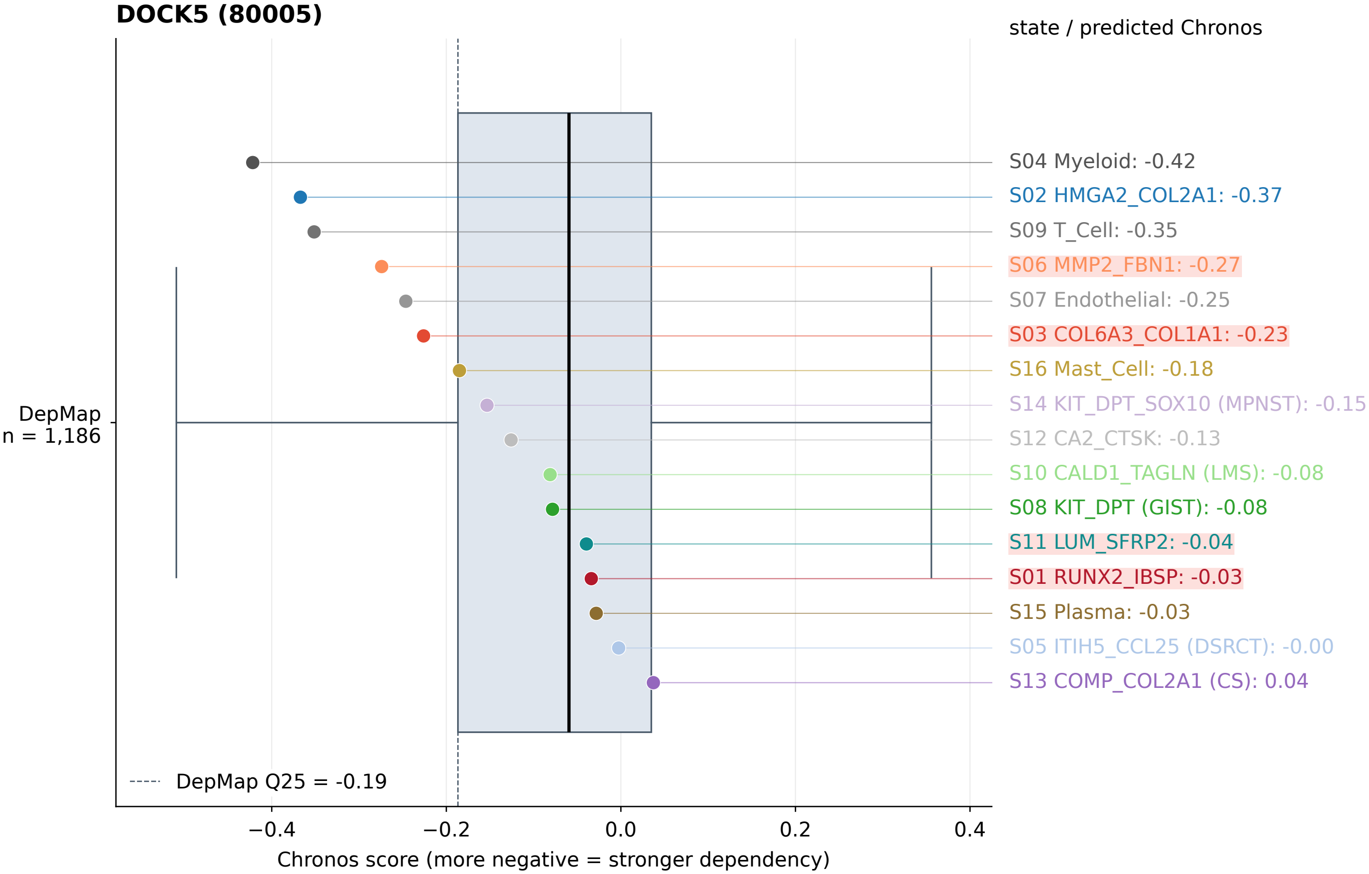

DOCK5 (80005)
state / predicted Chronos
S04 Myeloid: -0.42
S02 HMGA2_COL2A1: -0.37
S09 T_Cell: -0.35
S06 MMP2_FBN1: -0.27
S07 Endothelial: -0.25
S03 COL6A3_COL1A1: -0.23
S16 Mast_Cell: -0.18
S14 KIT_DPT_SOX10 (MPNST): -0.15
S12 CA2_CTSK: -0.13
S10 CALD1_TAGLN (LMS): -0.08
S08 KIT_DPT (GIST): -0.08
S11 LUM_SFRP2: -0.04
S01 RUNX2_IBSP: -0.03
S15 Plasma: -0.03
S05 ITIH5_CCL25 (DSRCT): -0.00
S13 COMP_COL2A1 (CS): 0.04
DepMap
n = 1,186
DepMap Q25 = -0.19
−0.4
−0.2
0.0
0.2
0.4
Chronos score (more negative = stronger dependency)

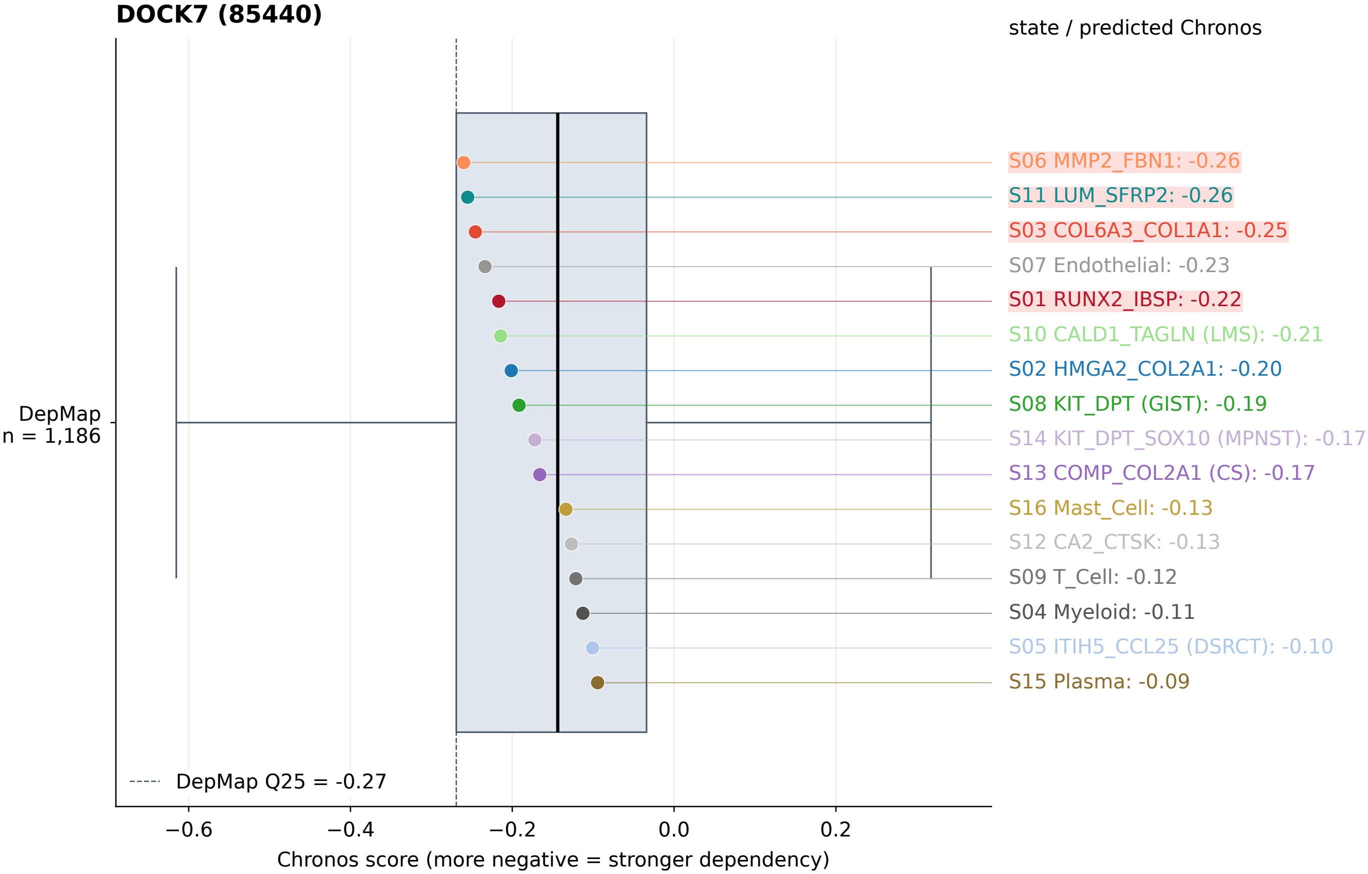

DOCK7 (85440)
state / predicted Chronos
S06 MMP2_FBN1: -0.26
S11 LUM_SFRP2: -0.26
S03 COL6A3_COL1A1: -0.25
S07 Endothelial: -0.23
S01 RUNX2_IBSP: -0.22
S10 CALD1_TAGLN (LMS): -0.21
S02 HMGA2_COL2A1: -0.20
S08 KIT_DPT (GIST): -0.19
S14 KIT_DPT_SOX10 (MPNST): -0.17
S13 COMP_COL2A1 (CS): -0.17
S16 Mast_Cell: -0.13
S12 CA2_CTSK: -0.13
S09 T_Cell: -0.12
S04 Myeloid: -0.11
S05 ITIH5_CCL25 (DSRCT): -0.10
S15 Plasma: -0.09
DepMap
n = 1,186
DepMap Q25 = -0.27
−0.6 −0.4 −0.2 0.0 0.2
Chronos score (more negative = stronger dependency)

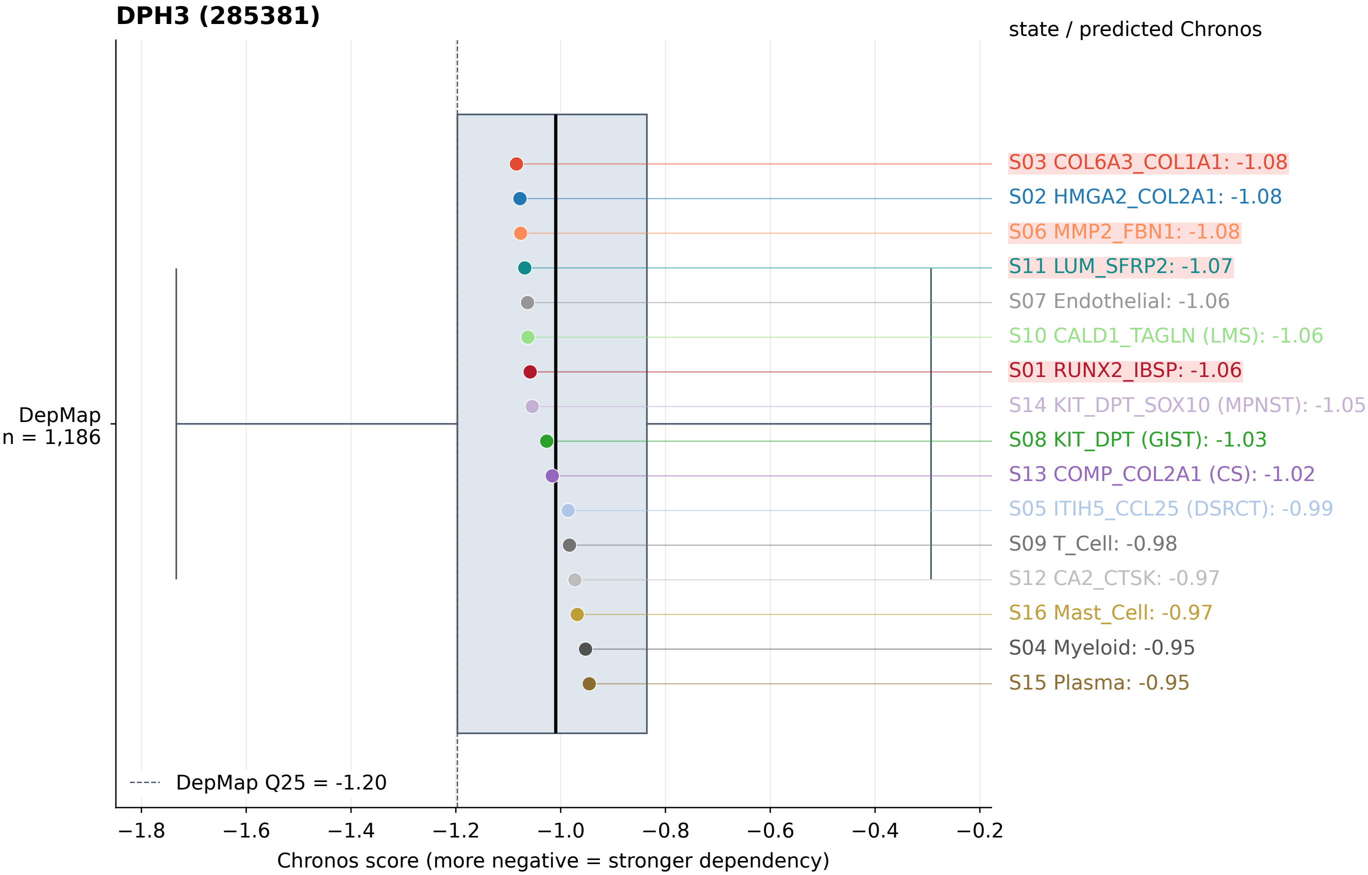

DPH3 (285381)
state / predicted Chronos
S03 COL6A3_COL1A1: -1.08
S02 HMGA2_COL2A1: -1.08
S06 MMP2_FBN1: -1.08
S11 LUM_SFRP2: -1.07
S07 Endothelial: -1.06
S10 CALD1_TAGLN (LMS): -1.06
S01 RUNX2_IBSP: -1.06
S14 KIT_DPT_SOX10 (MPNST): -1.05
S08 KIT_DPT (GIST): -1.03
S13 COMP_COL2A1 (CS): -1.02
S05 ITIH5_CCL25 (DSRCT): -0.99
S09 T_Cell: -0.98
S12 CA2_CTSK: -0.97
S16 Mast_Cell: -0.97
S04 Myeloid: -0.95
S15 Plasma: -0.95
DepMap
n = 1,186
DepMap Q25 = -1.20
−1.8 −1.6 −1.4 −1.2 −1.0 −0.8 −0.6 −0.4 −0.2
Chronos score (more negative = stronger dependency)

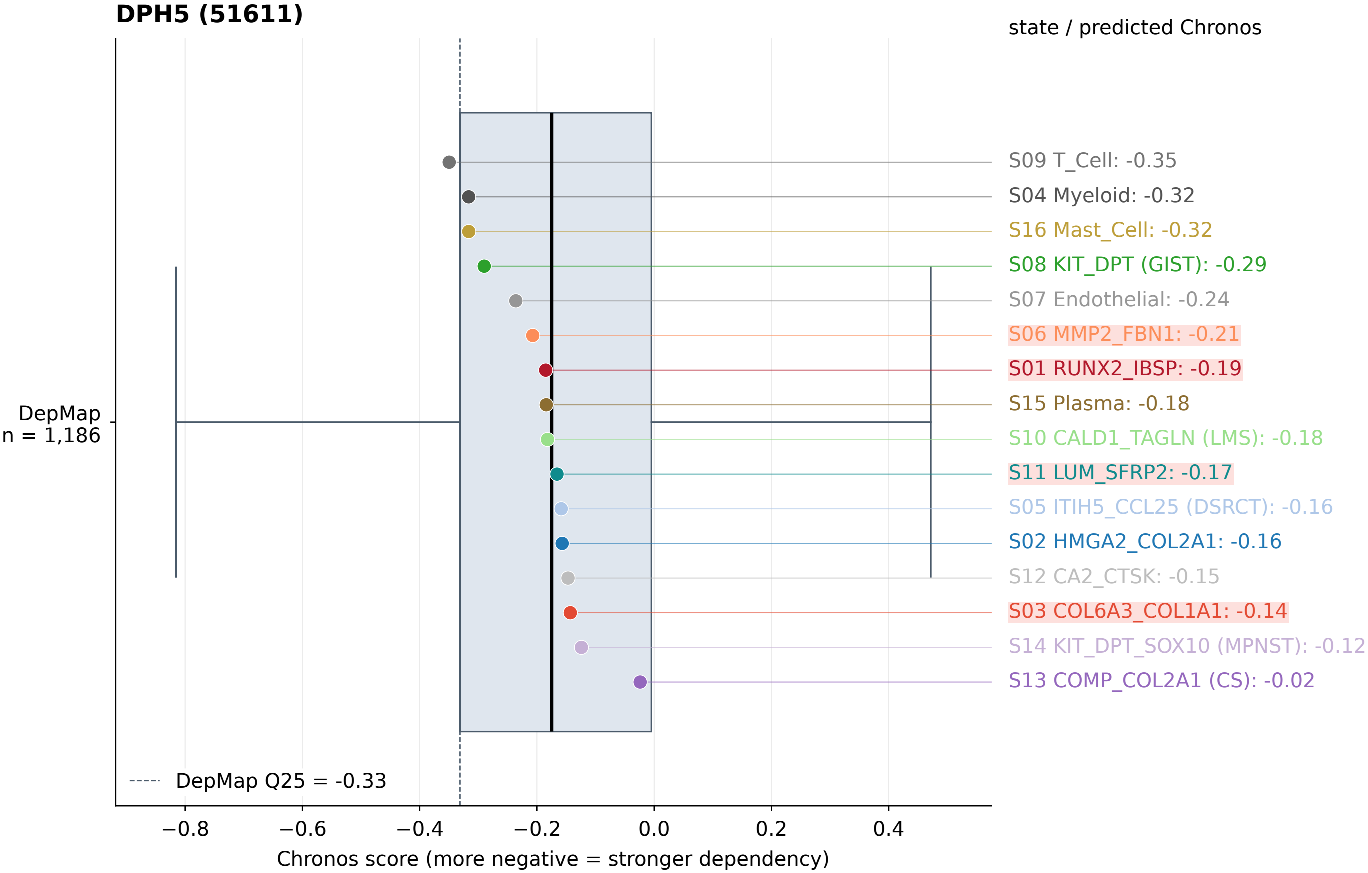

DPH5 (51611)
state / predicted Chronos
S09 T_Cell: -0.35
S04 Myeloid: -0.32
S16 Mast_Cell: -0.32
S08 KIT_DPT (GIST): -0.29
S07 Endothelial: -0.24
S06 MMP2_FBN1: -0.21
S01 RUNX2_IBSP: -0.19
S15 Plasma: -0.18
S10 CALD1_TAGLN (LMS): -0.18
S11 LUM_SFRP2: -0.17
S05 ITIH5_CCL25 (DSRCT): -0.16
S02 HMGA2_COL2A1: -0.16
S12 CA2_CTSK: -0.15
S03 COL6A3_COL1A1: -0.14
S14 KIT_DPT_SOX10 (MPNST): -0.12
S13 COMP_COL2A1 (CS): -0.02
DepMap
n = 1,186
DepMap Q25 = -0.33
−0.8 −0.6 −0.4 −0.2 0.0 0.2 0.4
Chronos score (more negative = stronger dependency)

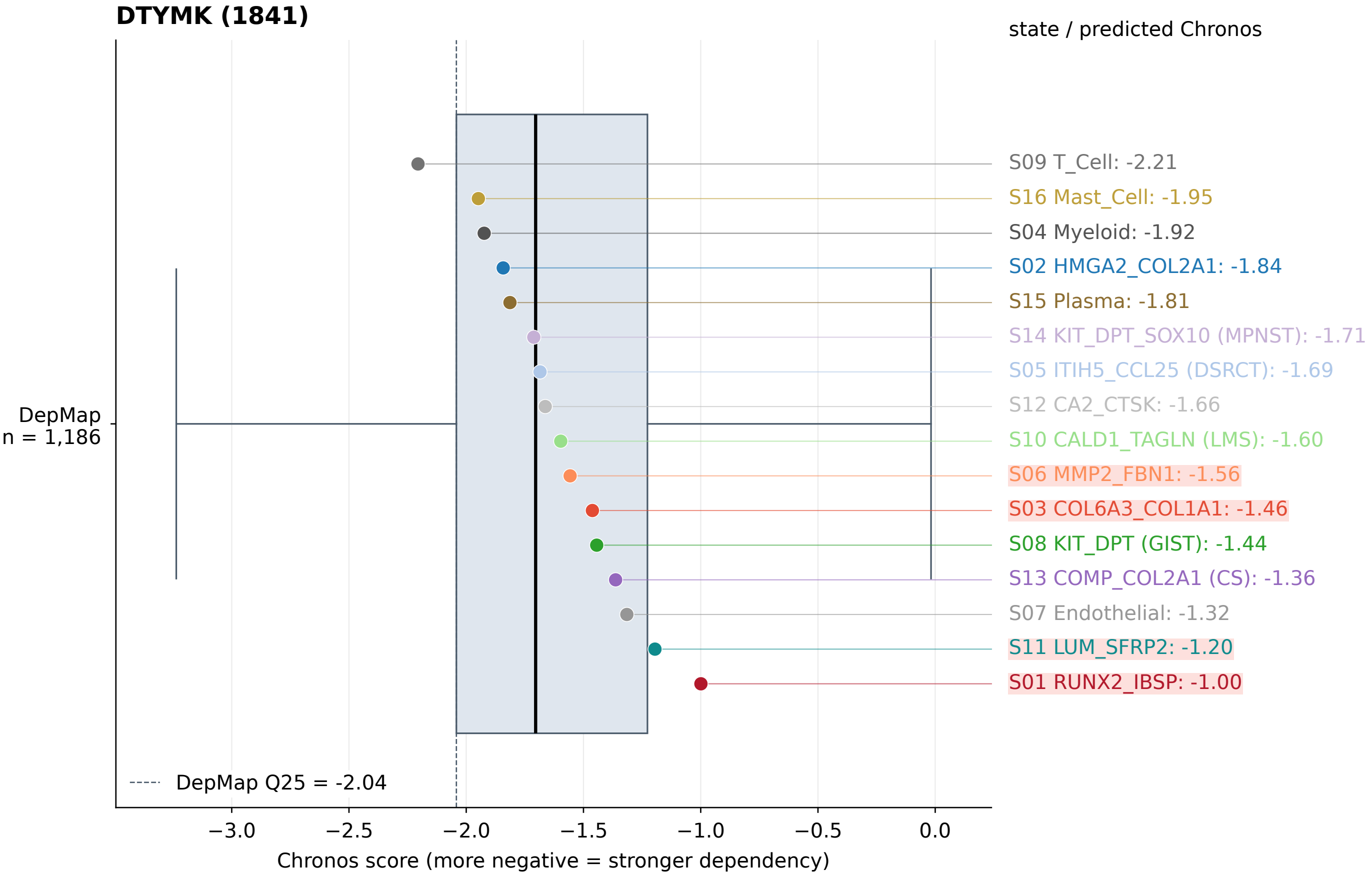

DTYMK (1841)
state / predicted Chronos
S09 T_Cell: -2.21
S16 Mast_Cell: -1.95
S04 Myeloid: -1.92
S02 HMGA2_COL2A1: -1.84
S15 Plasma: -1.81
S14 KIT_DPT_SOX10 (MPNST): -1.71
S05 ITIH5_CCL25 (DSRCT): -1.69
S12 CA2_CTSK: -1.66
S10 CALD1_TAGLN (LMS): -1.60
S06 MMP2_FBN1: -1.56
S03 COL6A3_COL1A1: -1.46
S08 KIT_DPT (GIST): -1.44
S13 COMP_COL2A1 (CS): -1.36
S07 Endothelial: -1.32
S11 LUM_SFRP2: -1.20
S01 RUNX2_IBSP: -1.00
DepMap
n = 1,186
DepMap Q25 = -2.04
−3.0 −2.5 −2.0 −1.5 −1.0 −0.5 0.0
Chronos score (more negative = stronger dependency)

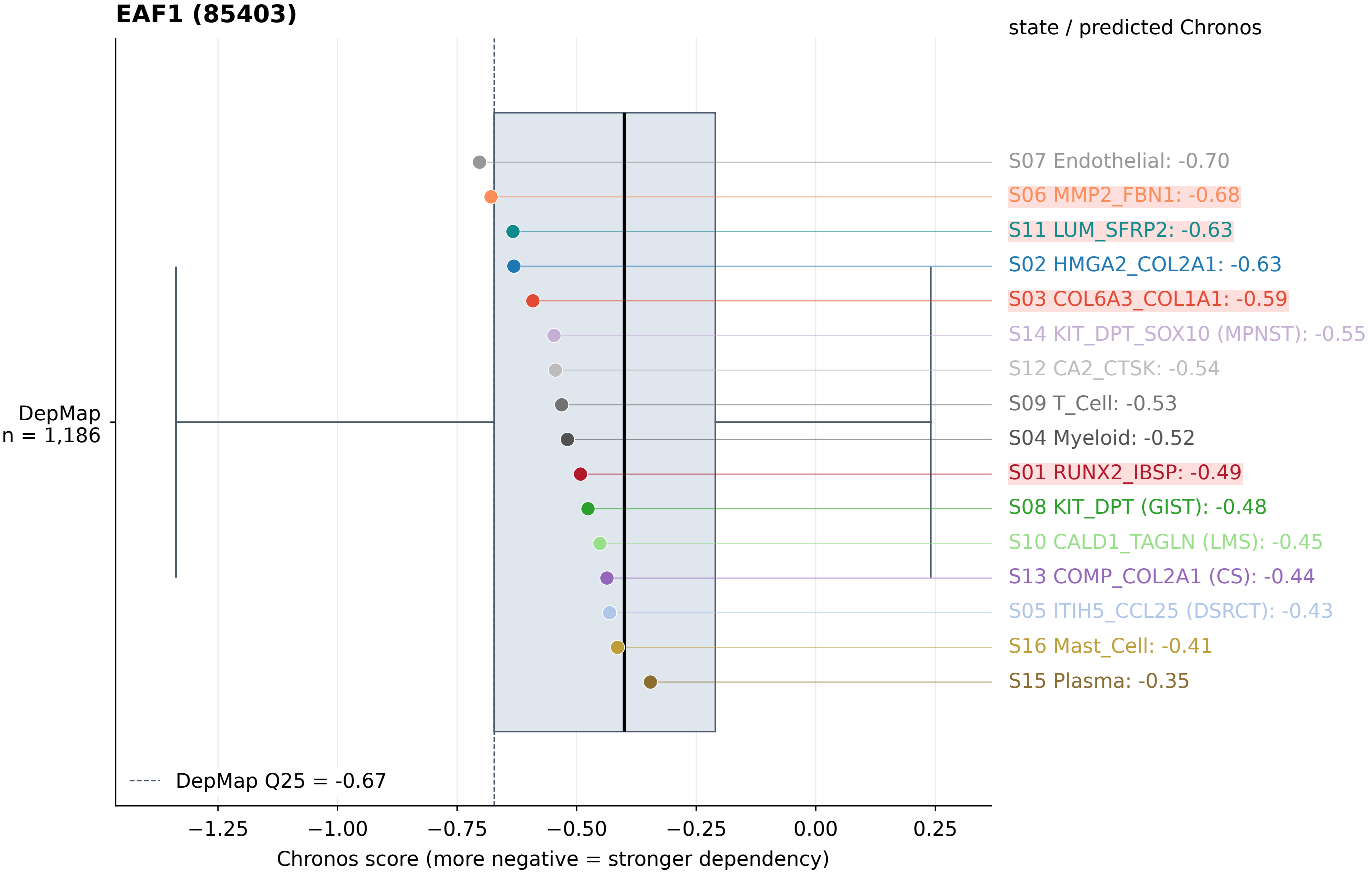

EAF1 (85403)
state / predicted Chronos
S07 Endothelial: -0.70
S06 MMP2_FBN1: -0.68
S11 LUM_SFRP2: -0.63
S02 HMGA2_COL2A1: -0.63
S03 COL6A3_COL1A1: -0.59
S14 KIT_DPT_SOX10 (MPNST): -0.55
S12 CA2_CTSK: -0.54
S09 T_Cell: -0.53
S04 Myeloid: -0.52
S01 RUNX2_IBSP: -0.49
S08 KIT_DPT (GIST): -0.48
S10 CALD1_TAGLN (LMS): -0.45
S13 COMP_COL2A1 (CS): -0.44
S05 ITIH5_CCL25 (DSRCT): -0.43
S16 Mast_Cell: -0.41
S15 Plasma: -0.35
DepMap
n = 1,186
DepMap Q25 = -0.67
−1.25
−1.00
−0.75
−0.50
−0.25
0.00
0.25
Chronos score (more negative = stronger dependency)

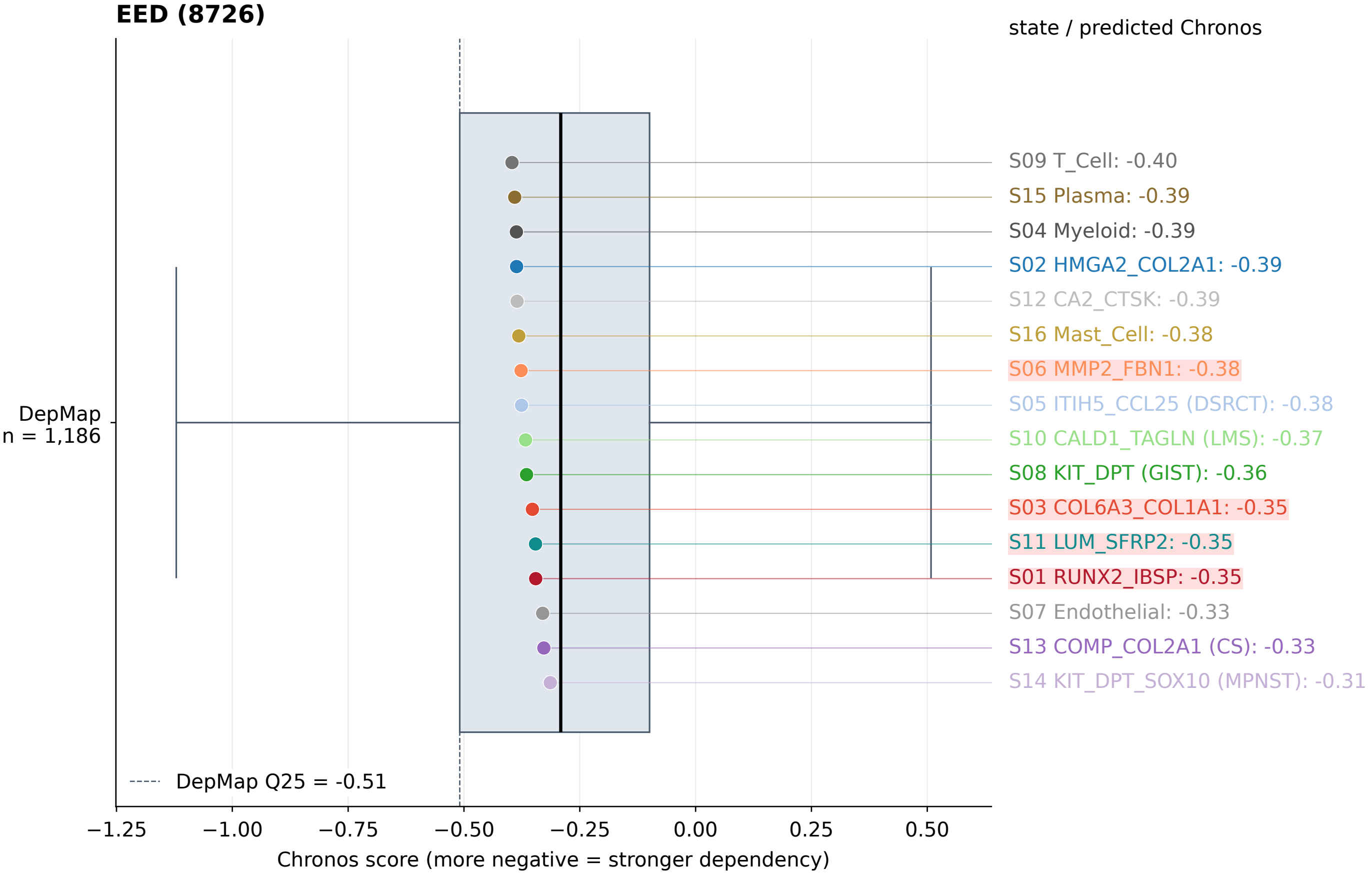

EED (8726)
state / predicted Chronos
S09 T_Cell: -0.40
S15 Plasma: -0.39
S04 Myeloid: -0.39
S02 HMGA2_COL2A1: -0.39
S12 CA2_CTSK: -0.39
S16 Mast_Cell: -0.38
S06 MMP2_FBN1: -0.38
S05 ITIH5_CCL25 (DSRCT): -0.38
S10 CALD1_TAGLN (LMS): -0.37
S08 KIT_DPT (GIST): -0.36
S03 COL6A3_COL1A1: -0.35
S11 LUM_SFRP2: -0.35
S01 RUNX2_IBSP: -0.35
S07 Endothelial: -0.33
S13 COMP_COL2A1 (CS): -0.33
S14 KIT_DPT_SOX10 (MPNST): -0.31
DepMap
n = 1,186
DepMap Q25 = -0.51
−1.25 −1.00 −0.75 −0.50 −0.25 0.00 0.25 0.50
Chronos score (more negative = stronger dependency)

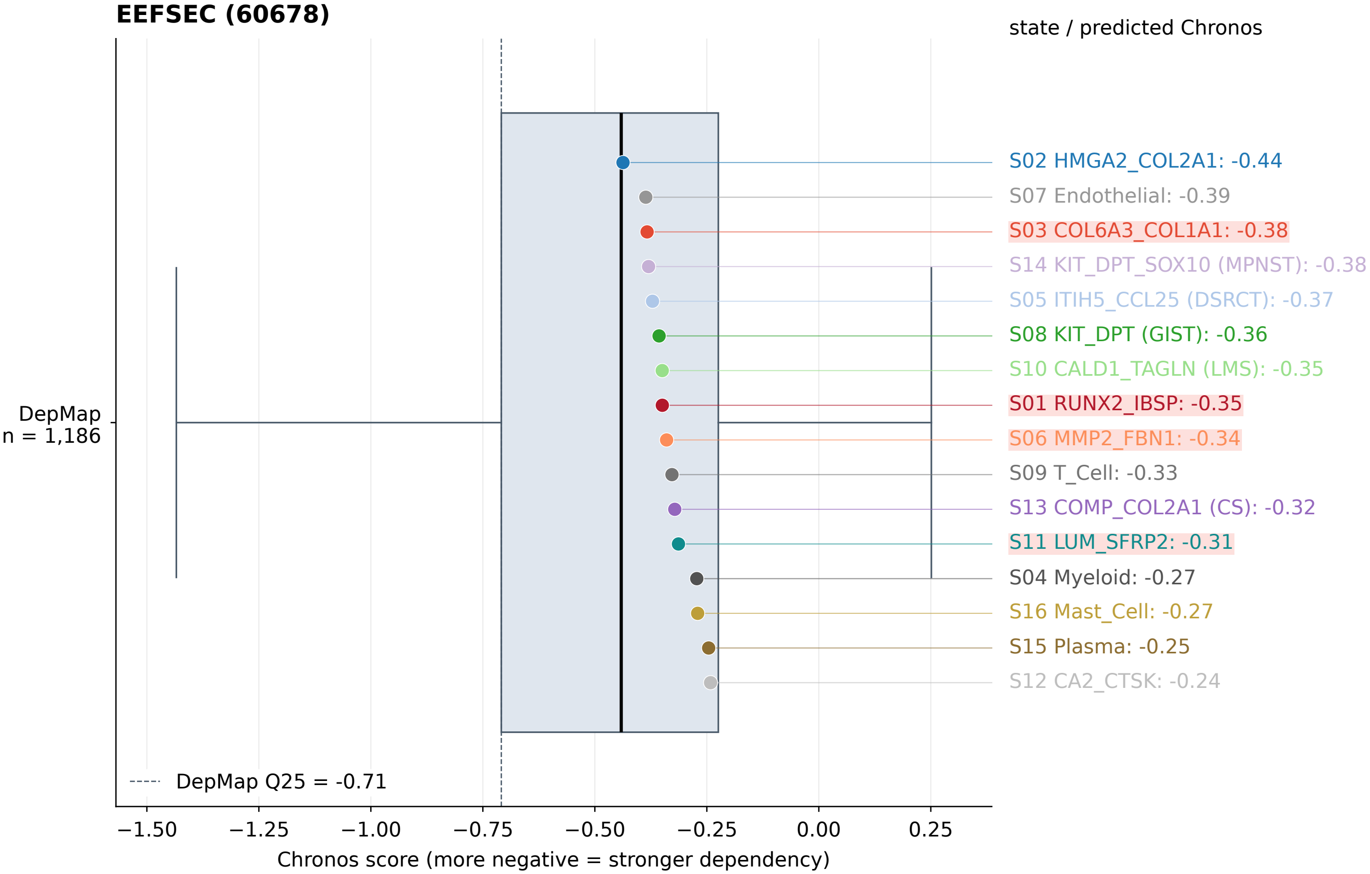

EEFSEC (60678)
state / predicted Chronos
S02 HMGA2_COL2A1: -0.44
S07 Endothelial: -0.39
S03 COL6A3_COL1A1: -0.38
S14 KIT_DPT_SOX10 (MPNST): -0.38
S05 ITIH5_CCL25 (DSRCT): -0.37
S08 KIT_DPT (GIST): -0.36
S10 CALD1_TAGLN (LMS): -0.35
S01 RUNX2_IBSP: -0.35
S06 MMP2_FBN1: -0.34
S09 T_Cell: -0.33
S13 COMP_COL2A1 (CS): -0.32
S11 LUM_SFRP2: -0.31
S04 Myeloid: -0.27
S16 Mast_Cell: -0.27
S15 Plasma: -0.25
S12 CA2_CTSK: -0.24
DepMap
n = 1,186
DepMap Q25 = -0.71
−1.50 −1.25 −1.00 −0.75 −0.50 −0.25 0.00 0.25
Chronos score (more negative = stronger dependency)

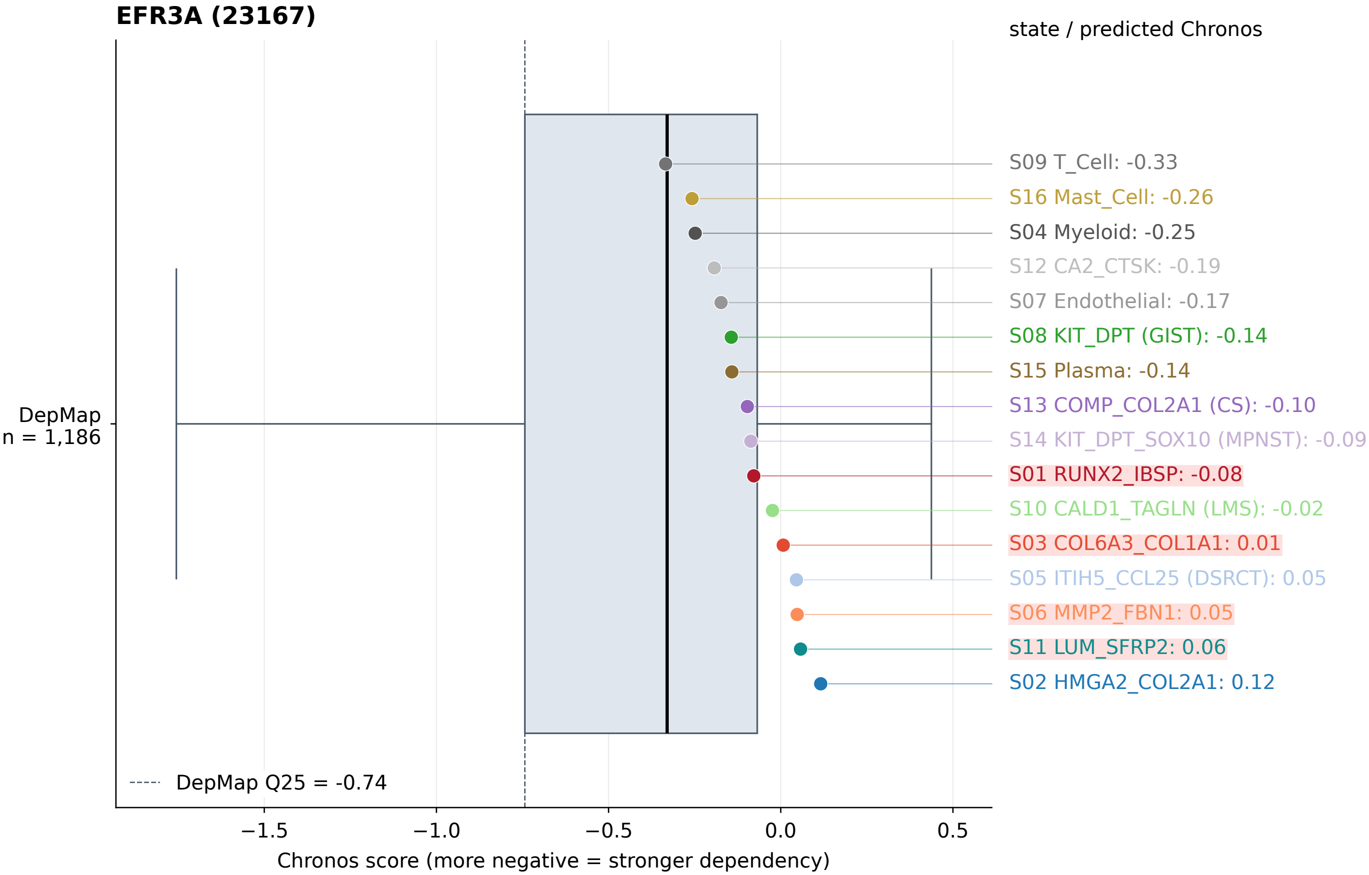

EFR3A (23167)
state / predicted Chronos
S09 T_Cell: -0.33
S16 Mast_Cell: -0.26
S04 Myeloid: -0.25
S12 CA2_CTSK: -0.19
S07 Endothelial: -0.17
S08 KIT_DPT (GIST): -0.14
S15 Plasma: -0.14
S13 COMP_COL2A1 (CS): -0.10
S14 KIT_DPT_SOX10 (MPNST): -0.09
S01 RUNX2_IBSP: -0.08
S10 CALD1_TAGLN (LMS): -0.02
S03 COL6A3_COL1A1: 0.01
S05 ITIH5_CCL25 (DSRCT): 0.05
S06 MMP2_FBN1: 0.05
S11 LUM_SFRP2: 0.06
S02 HMGA2_COL2A1: 0.12
DepMap
n = 1,186
DepMap Q25 = -0.74
−1.5
−1.0
−0.5
0.0
0.5
Chronos score (more negative = stronger dependency)

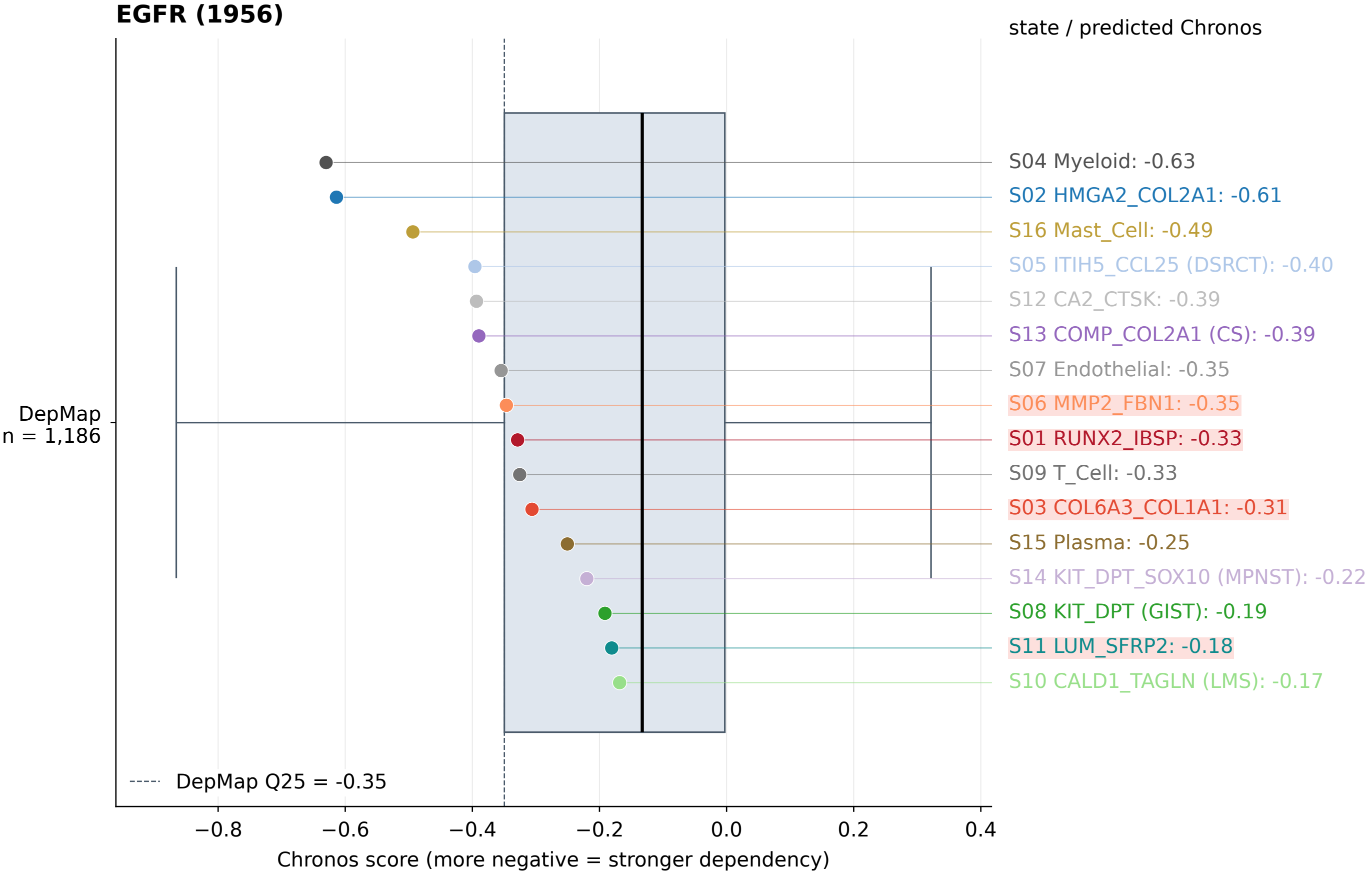

EGFR (1956)
state / predicted Chronos
S04 Myeloid: -0.63
S02 HMGA2_COL2A1: -0.61
S16 Mast_Cell: -0.49
S05 ITIH5_CCL25 (DSRCT): -0.40
S12 CA2_CTSK: -0.39
S13 COMP_COL2A1 (CS): -0.39
S07 Endothelial: -0.35
S06 MMP2_FBN1: -0.35
S01 RUNX2_IBSP: -0.33
S09 T_Cell: -0.33
S03 COL6A3_COL1A1: -0.31
S15 Plasma: -0.25
S14 KIT_DPT_SOX10 (MPNST): -0.22
S08 KIT_DPT (GIST): -0.19
S11 LUM_SFRP2: -0.18
S10 CALD1_TAGLN (LMS): -0.17
DepMap
n = 1,186
DepMap Q25 = -0.35
−0.8
−0.6
−0.4
−0.2
0.0
0.2
0.4
Chronos score (more negative = stronger dependency)

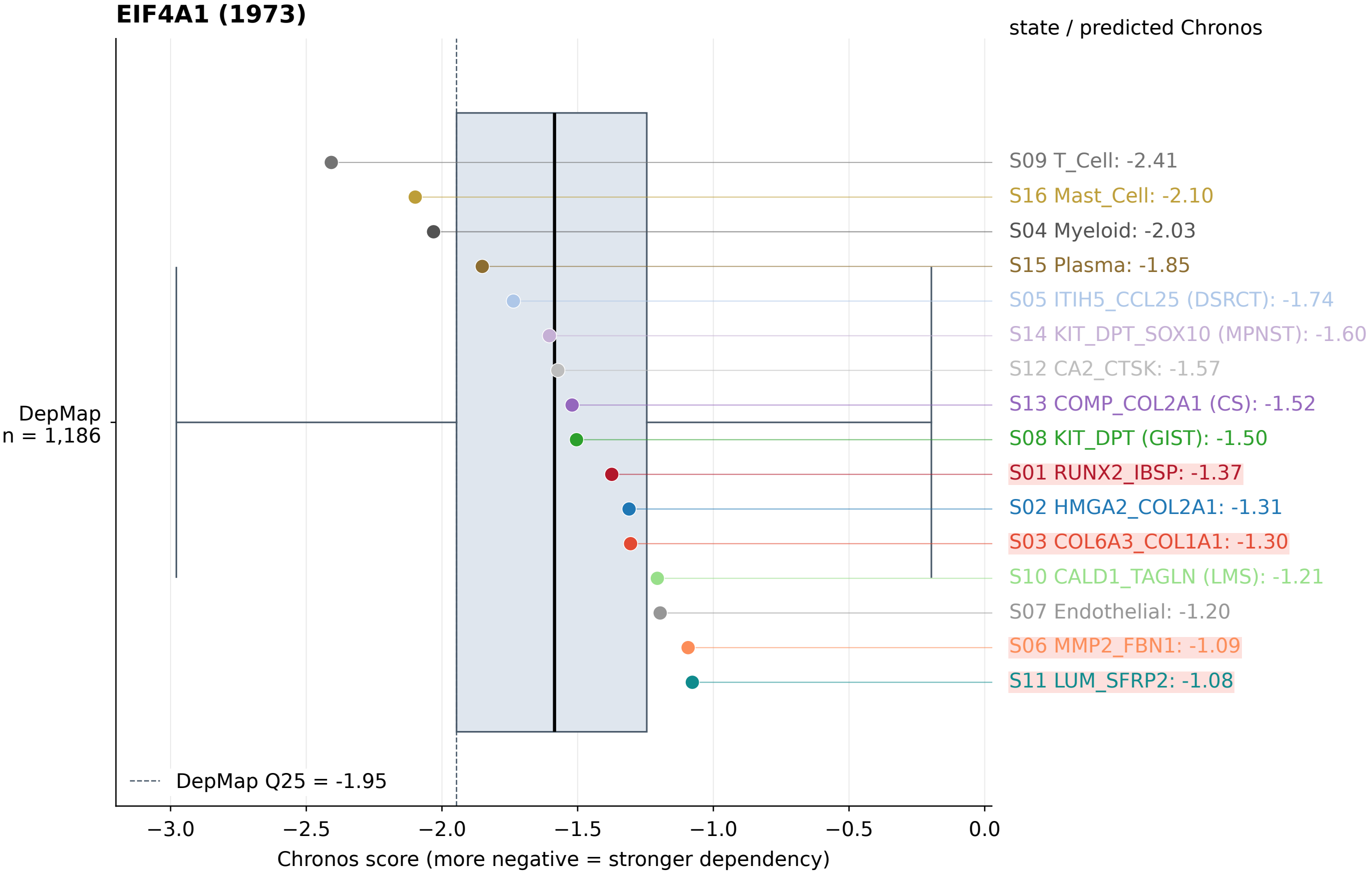

EIF4A1 (1973)
state / predicted Chronos
S09 T_Cell: -2.41
S16 Mast_Cell: -2.10
S04 Myeloid: -2.03
S15 Plasma: -1.85
S05 ITIH5_CCL25 (DSRCT): -1.74
S14 KIT_DPT_SOX10 (MPNST): -1.60
S12 CA2_CTSK: -1.57
S13 COMP_COL2A1 (CS): -1.52
S08 KIT_DPT (GIST): -1.50
S01 RUNX2_IBSP: -1.37
S02 HMGA2_COL2A1: -1.31
S03 COL6A3_COL1A1: -1.30
S10 CALD1_TAGLN (LMS): -1.21
S07 Endothelial: -1.20
S06 MMP2_FBN1: -1.09
S11 LUM_SFRP2: -1.08
DepMap
n = 1,186
DepMap Q25 = -1.95
−3.0 −2.5 −2.0 −1.5 −1.0 −0.5 0.0
Chronos score (more negative = stronger dependency)

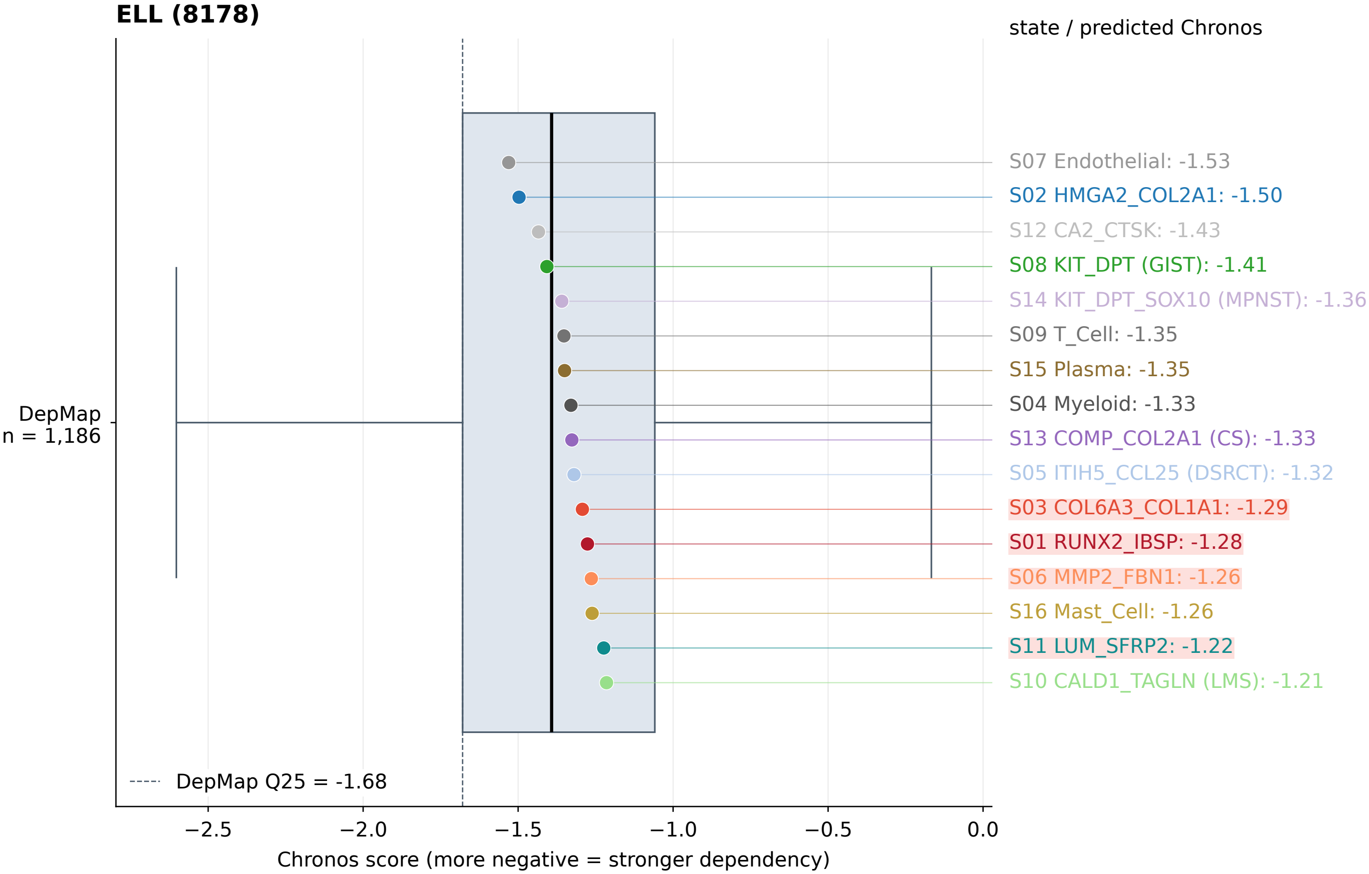

ELL (8178)
state / predicted Chronos
S07 Endothelial: -1.53
S02 HMGA2_COL2A1: -1.50
S12 CA2_CTSK: -1.43
S08 KIT_DPT (GIST): -1.41
S14 KIT_DPT_SOX10 (MPNST): -1.36
S09 T_Cell: -1.35
S15 Plasma: -1.35
S04 Myeloid: -1.33
S13 COMP_COL2A1 (CS): -1.33
S05 ITIH5_CCL25 (DSRCT): -1.32
S03 COL6A3_COL1A1: -1.29
S01 RUNX2_IBSP: -1.28
S06 MMP2_FBN1: -1.26
S16 Mast_Cell: -1.26
S11 LUM_SFRP2: -1.22
S10 CALD1_TAGLN (LMS): -1.21
DepMap
n = 1,186
DepMap Q25 = -1.68
−2.5
−2.0
−1.5
−1.0
−0.5
0.0
Chronos score (more negative = stronger dependency)

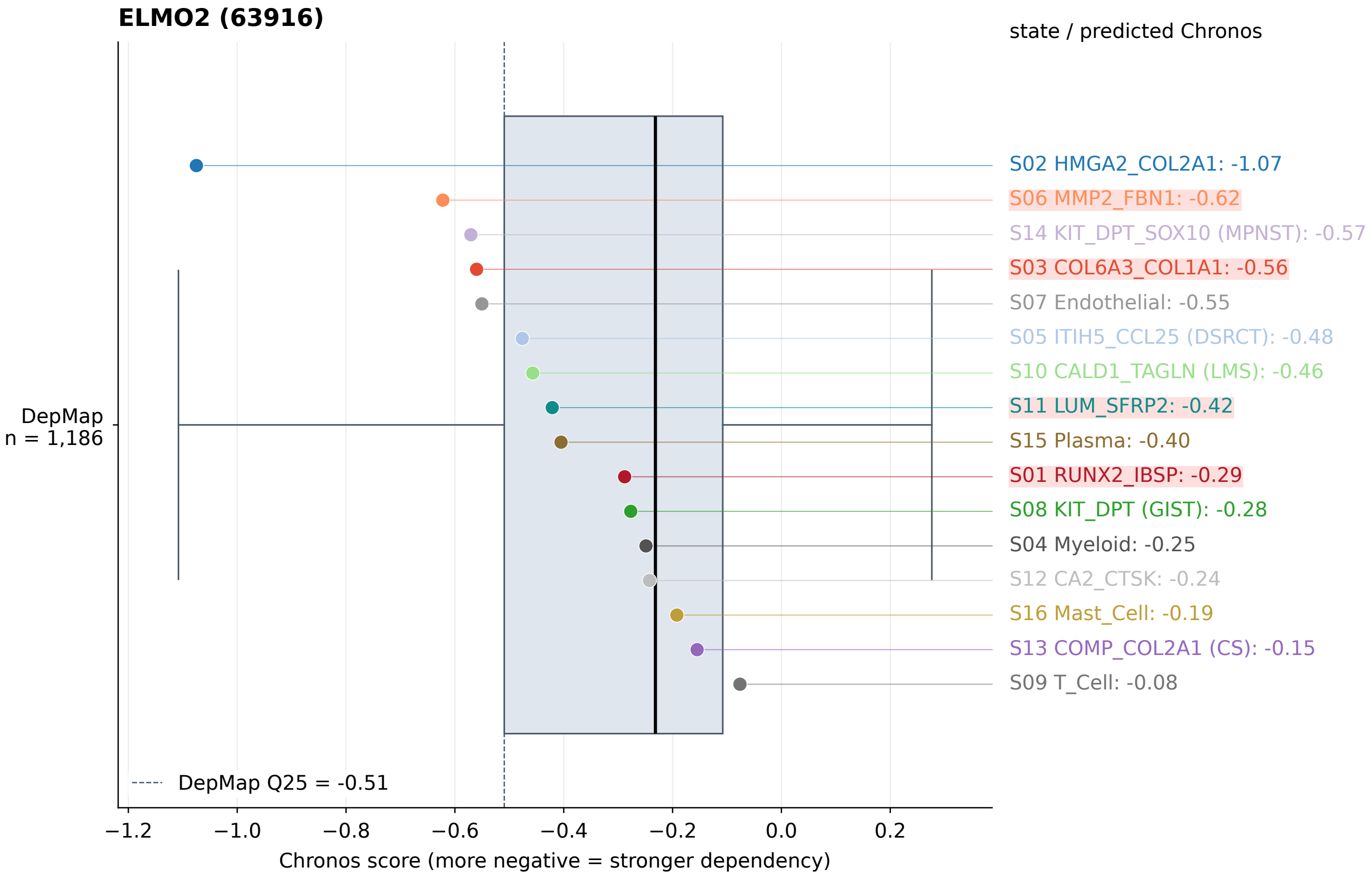

ELMO2 (63916)
state / predicted Chronos
S02 HMGA2_COL2A1: -1.07
S06 MMP2_FBN1: -0.62
S14 KIT_DPT_SOX10 (MPNST): -0.57
S03 COL6A3_COL1A1: -0.56
S07 Endothelial: -0.55
S05 ITIH5_CCL25 (DSRCT): -0.48
S10 CALD1_TAGLN (LMS): -0.46
S11 LUM_SFRP2: -0.42
S15 Plasma: -0.40
S01 RUNX2_IBSP: -0.29
S08 KIT_DPT (GIST): -0.28
S04 Myeloid: -0.25
S12 CA2_CTSK: -0.24
S16 Mast_Cell: -0.19
S13 COMP_COL2A1 (CS): -0.15
S09 T_Cell: -0.08
DepMap
n = 1,186
DepMap Q25 = -0.51
−1.2 −1.0 −0.8 −0.6 −0.4 −0.2 0.0 0.2
Chronos score (more negative = stronger dependency)

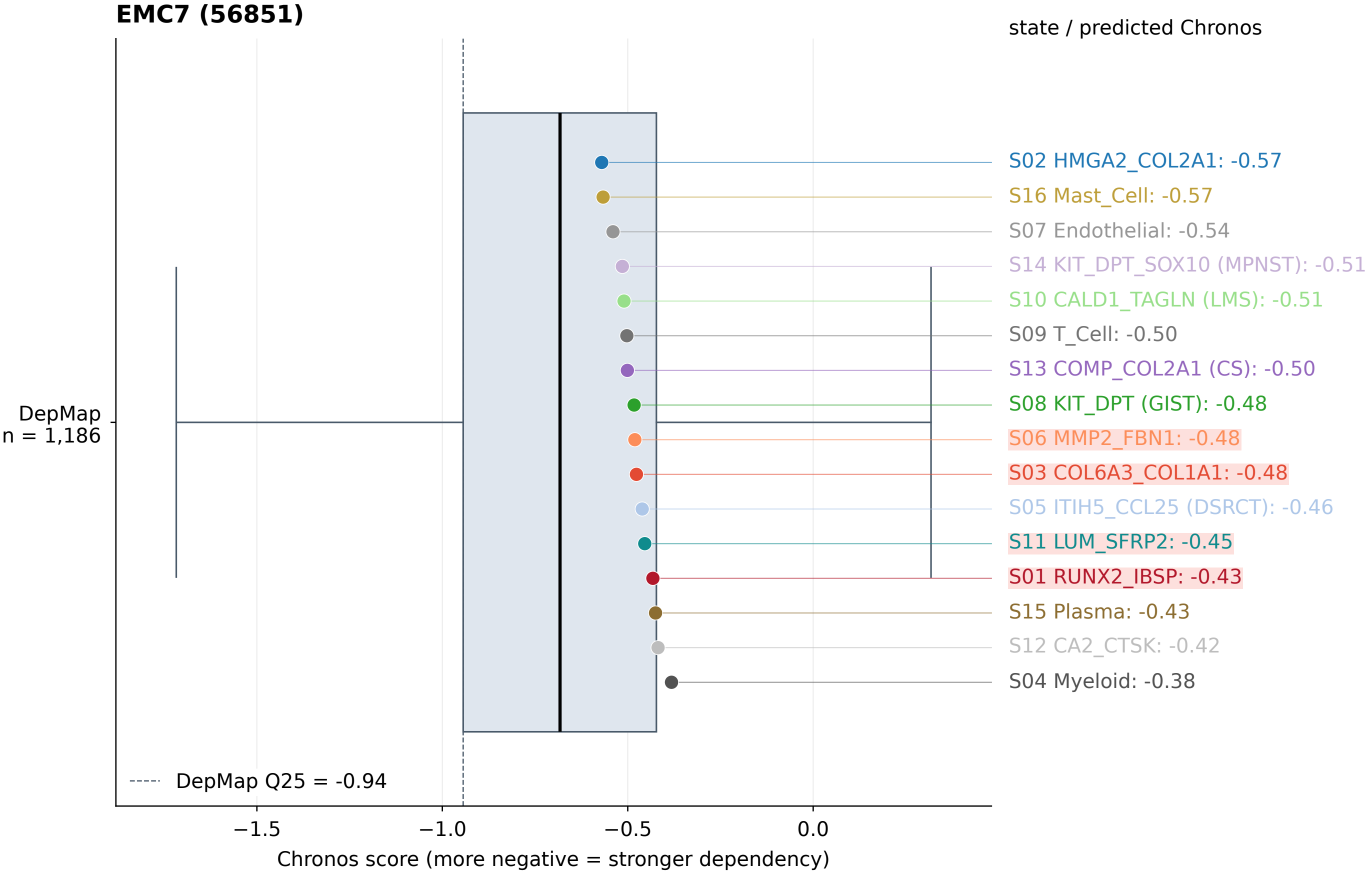

EMC7 (56851)
state / predicted Chronos
S02 HMGA2_COL2A1: -0.57
S16 Mast_Cell: -0.57
S07 Endothelial: -0.54
S14 KIT_DPT_SOX10 (MPNST): -0.51
S10 CALD1_TAGLN (LMS): -0.51
S09 T_Cell: -0.50
S13 COMP_COL2A1 (CS): -0.50
S08 KIT_DPT (GIST): -0.48
S06 MMP2_FBN1: -0.48
S03 COL6A3_COL1A1: -0.48
S05 ITIH5_CCL25 (DSRCT): -0.46
S11 LUM_SFRP2: -0.45
S01 RUNX2_IBSP: -0.43
S15 Plasma: -0.43
S12 CA2_CTSK: -0.42
S04 Myeloid: -0.38
DepMap
n = 1,186
DepMap Q25 = -0.94
−1.5
−1.0
−0.5
0.0
Chronos score (more negative = stronger dependency)

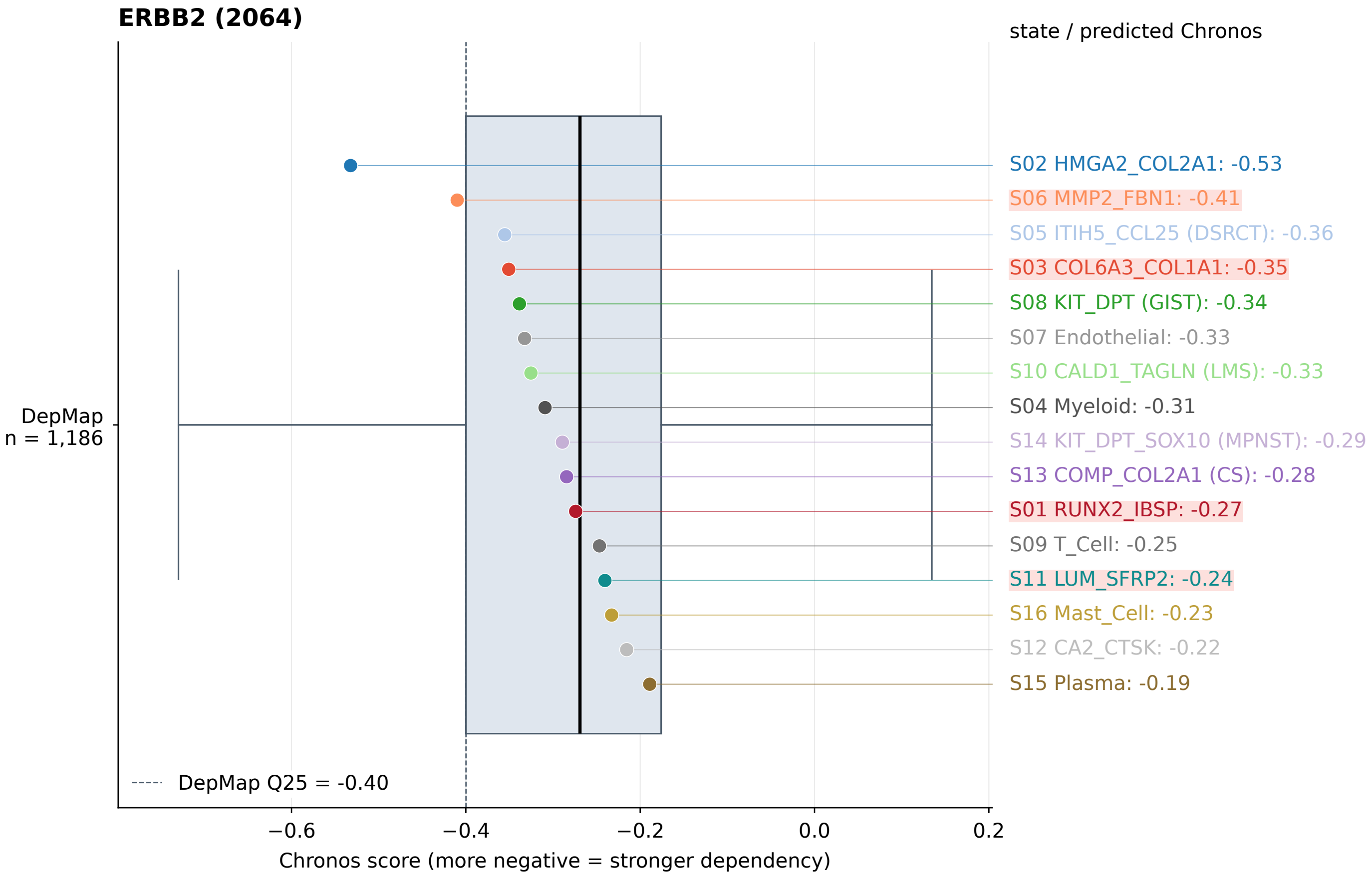

ERBB2 (2064)
state / predicted Chronos
S02 HMGA2_COL2A1: -0.53
S06 MMP2_FBN1: -0.41
S05 ITIH5_CCL25 (DSRCT): -0.36
S03 COL6A3_COL1A1: -0.35
S08 KIT_DPT (GIST): -0.34
S07 Endothelial: -0.33
S10 CALD1_TAGLN (LMS): -0.33
S04 Myeloid: -0.31
S14 KIT_DPT_SOX10 (MPNST): -0.29
S13 COMP_COL2A1 (CS): -0.28
S01 RUNX2_IBSP: -0.27
S09 T_Cell: -0.25
S11 LUM_SFRP2: -0.24
S16 Mast_Cell: -0.23
S12 CA2_CTSK: -0.22
S15 Plasma: -0.19
DepMap
n = 1,186
DepMap Q25 = -0.40
−0.6
−0.4
−0.2
0.0
0.2
Chronos score (more negative = stronger dependency)

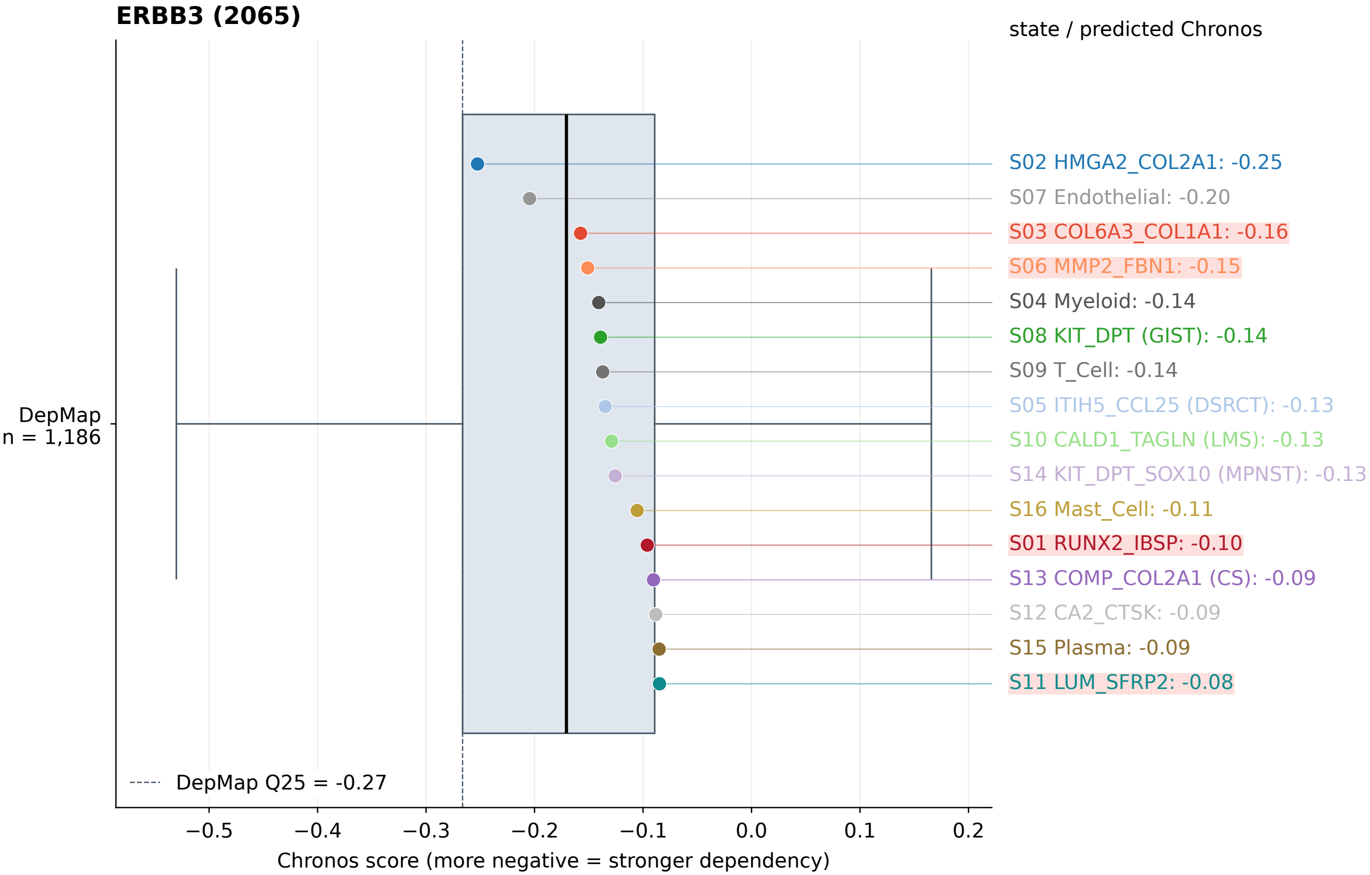

ERBB3 (2065)
state / predicted Chronos
S02 HMGA2_COL2A1: -0.25
S07 Endothelial: -0.20
S03 COL6A3_COL1A1: -0.16
S06 MMP2_FBN1: -0.15
S04 Myeloid: -0.14
S08 KIT_DPT (GIST): -0.14
S09 T_Cell: -0.14
S05 ITIH5_CCL25 (DSRCT): -0.13
S10 CALD1_TAGLN (LMS): -0.13
S14 KIT_DPT_SOX10 (MPNST): -0.13
S16 Mast_Cell: -0.11
S01 RUNX2_IBSP: -0.10
S13 COMP_COL2A1 (CS): -0.09
S12 CA2_CTSK: -0.09
S15 Plasma: -0.09
S11 LUM_SFRP2: -0.08
DepMap
n = 1,186
DepMap Q25 = -0.27
−0.5 −0.4 −0.3 −0.2 −0.1 0.0 0.1 0.2
Chronos score (more negative = stronger dependency)

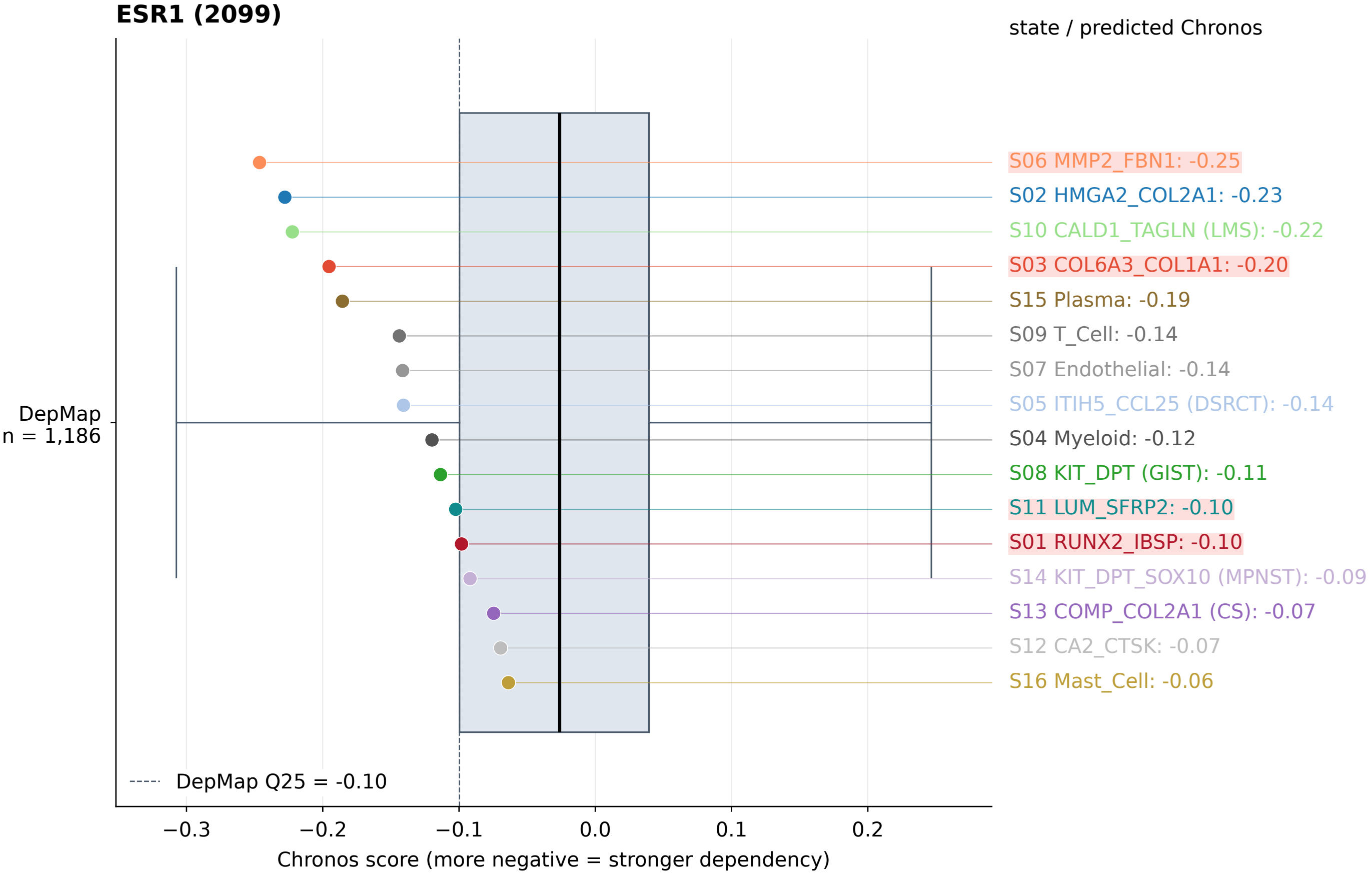

ESR1 (2099)
state / predicted Chronos
S06 MMP2_FBN1: -0.25
S02 HMGA2_COL2A1: -0.23
S10 CALD1_TAGLN (LMS): -0.22
S03 COL6A3_COL1A1: -0.20
S15 Plasma: -0.19
S09 T_Cell: -0.14
S07 Endothelial: -0.14
S05 ITIH5_CCL25 (DSRCT): -0.14
S04 Myeloid: -0.12
S08 KIT_DPT (GIST): -0.11
S11 LUM_SFRP2: -0.10
S01 RUNX2_IBSP: -0.10
S14 KIT_DPT_SOX10 (MPNST): -0.09
S13 COMP_COL2A1 (CS): -0.07
S12 CA2_CTSK: -0.07
S16 Mast_Cell: -0.06
DepMap
n = 1,186
DepMap Q25 = -0.10
−0.3
−0.2
−0.1
0.0
0.1
0.2
Chronos score (more negative = stronger dependency)

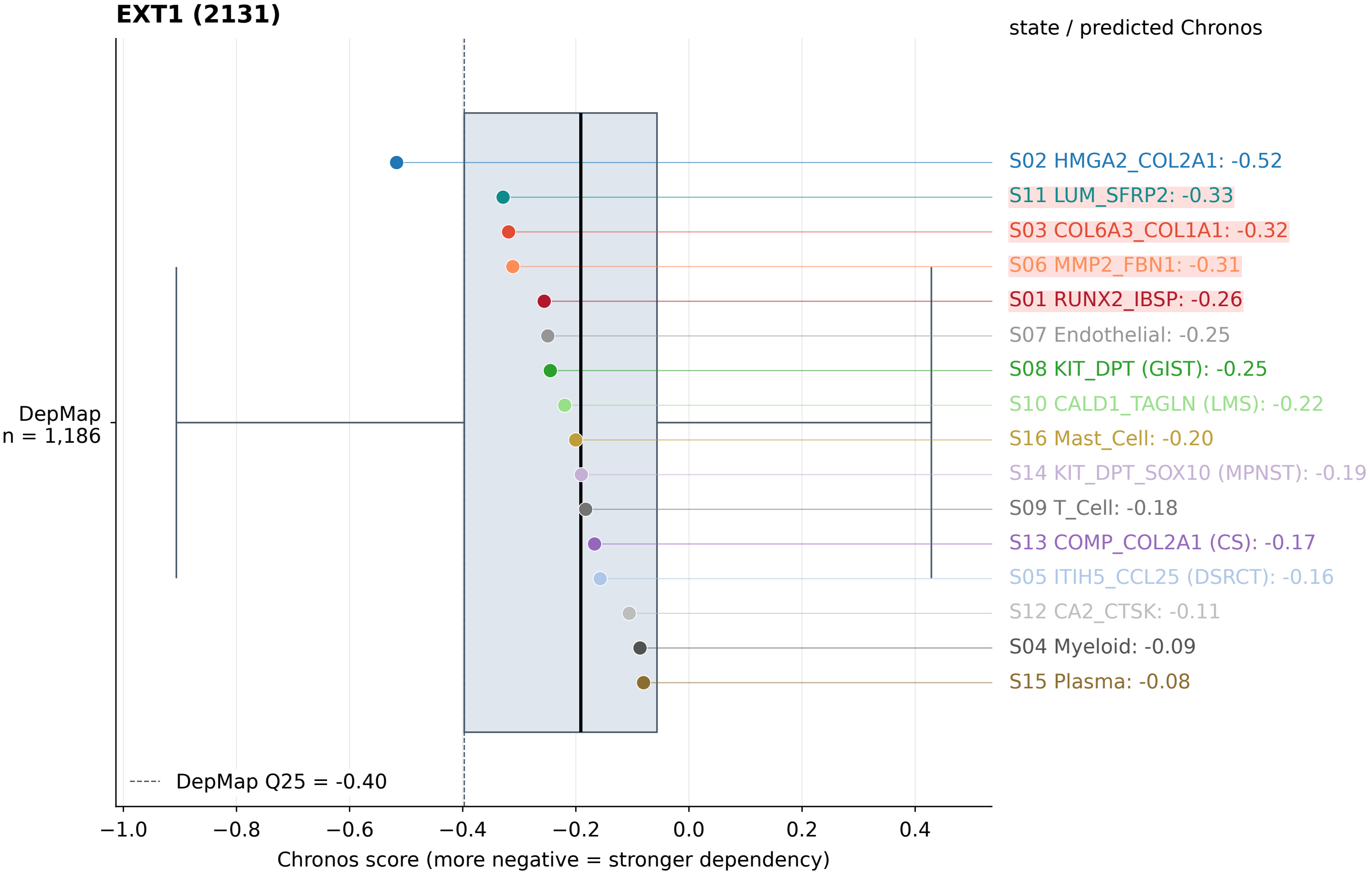

EXT1 (2131)
state / predicted Chronos
S02 HMGA2_COL2A1: -0.52
S11 LUM_SFRP2: -0.33
S03 COL6A3_COL1A1: -0.32
S06 MMP2_FBN1: -0.31
S01 RUNX2_IBSP: -0.26
S07 Endothelial: -0.25
S08 KIT_DPT (GIST): -0.25
S10 CALD1_TAGLN (LMS): -0.22
S16 Mast_Cell: -0.20
S14 KIT_DPT_SOX10 (MPNST): -0.19
S09 T_Cell: -0.18
S13 COMP_COL2A1 (CS): -0.17
S05 ITIH5_CCL25 (DSRCT): -0.16
S12 CA2_CTSK: -0.11
S04 Myeloid: -0.09
S15 Plasma: -0.08
DepMap
n = 1,186
DepMap Q25 = -0.40
−1.0 −0.8 −0.6 −0.4 −0.2 0.0 0.2 0.4
Chronos score (more negative = stronger dependency)

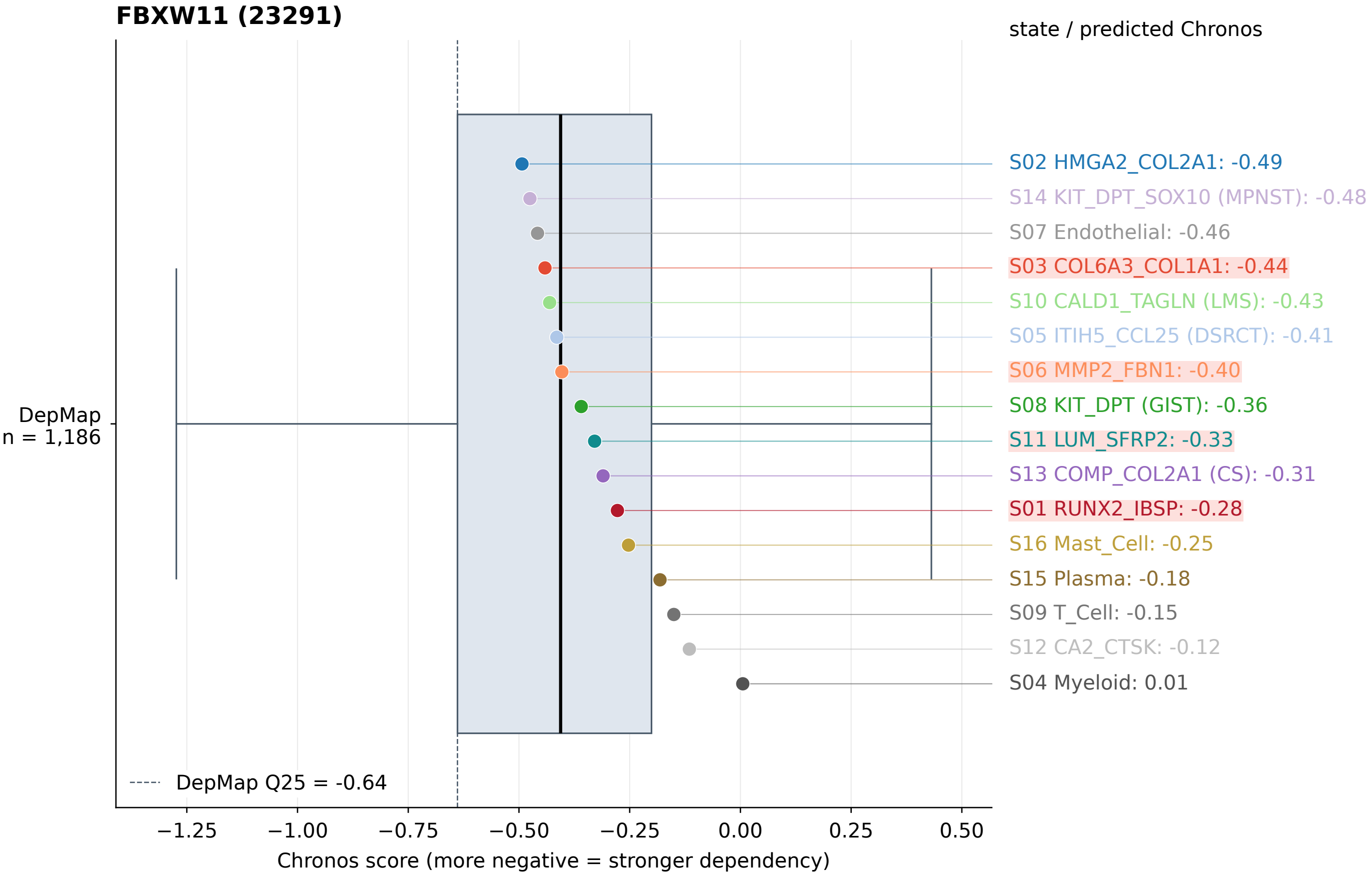

FBXW11 (23291)
state / predicted Chronos
S02 HMGA2_COL2A1: -0.49
S14 KIT_DPT_SOX10 (MPNST): -0.48
S07 Endothelial: -0.46
S03 COL6A3_COL1A1: -0.44
S10 CALD1_TAGLN (LMS): -0.43
S05 ITIH5_CCL25 (DSRCT): -0.41
S06 MMP2_FBN1: -0.40
S08 KIT_DPT (GIST): -0.36
S11 LUM_SFRP2: -0.33
S13 COMP_COL2A1 (CS): -0.31
S01 RUNX2_IBSP: -0.28
S16 Mast_Cell: -0.25
S15 Plasma: -0.18
S09 T_Cell: -0.15
S12 CA2_CTSK: -0.12
S04 Myeloid: 0.01
DepMap
n = 1,186
DepMap Q25 = -0.64
−1.25
−1.00
−0.75
−0.50
−0.25
0.00
0.25
0.50
Chronos score (more negative = stronger dependency)

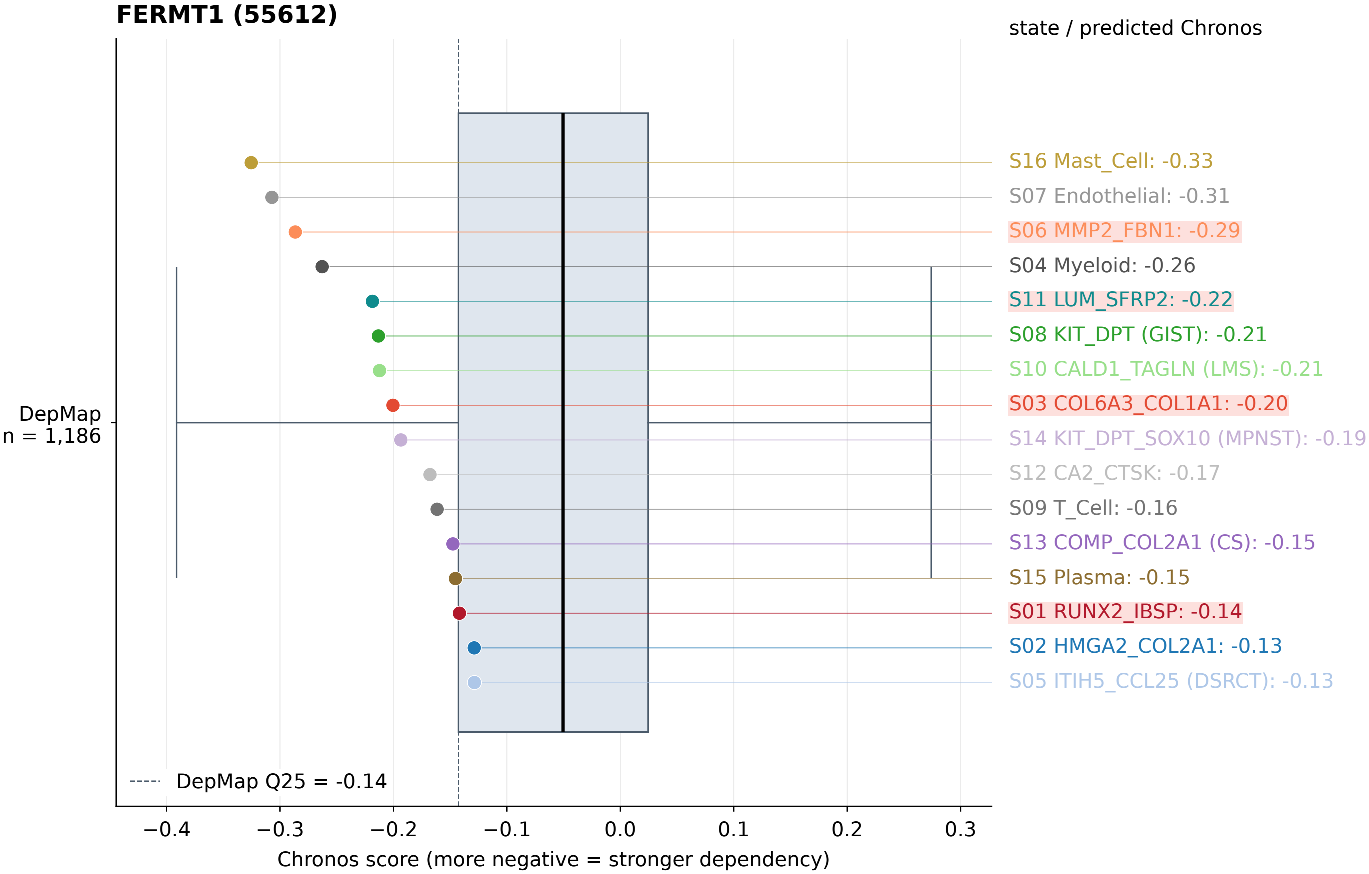

FERMT1 (55612)
state / predicted Chronos
S16 Mast_Cell: -0.33
S07 Endothelial: -0.31
S06 MMP2_FBN1: -0.29
S04 Myeloid: -0.26
S11 LUM_SFRP2: -0.22
S08 KIT_DPT (GIST): -0.21
S10 CALD1_TAGLN (LMS): -0.21
S03 COL6A3_COL1A1: -0.20
S14 KIT_DPT_SOX10 (MPNST): -0.19
S12 CA2_CTSK: -0.17
S09 T_Cell: -0.16
S13 COMP_COL2A1 (CS): -0.15
S15 Plasma: -0.15
S01 RUNX2_IBSP: -0.14
S02 HMGA2_COL2A1: -0.13
S05 ITIH5_CCL25 (DSRCT): -0.13
DepMap
n = 1,186
DepMap Q25 = -0.14
−0.4
−0.3
−0.2
−0.1
0.0
0.1
0.2
0.3
Chronos score (more negative = stronger dependency)

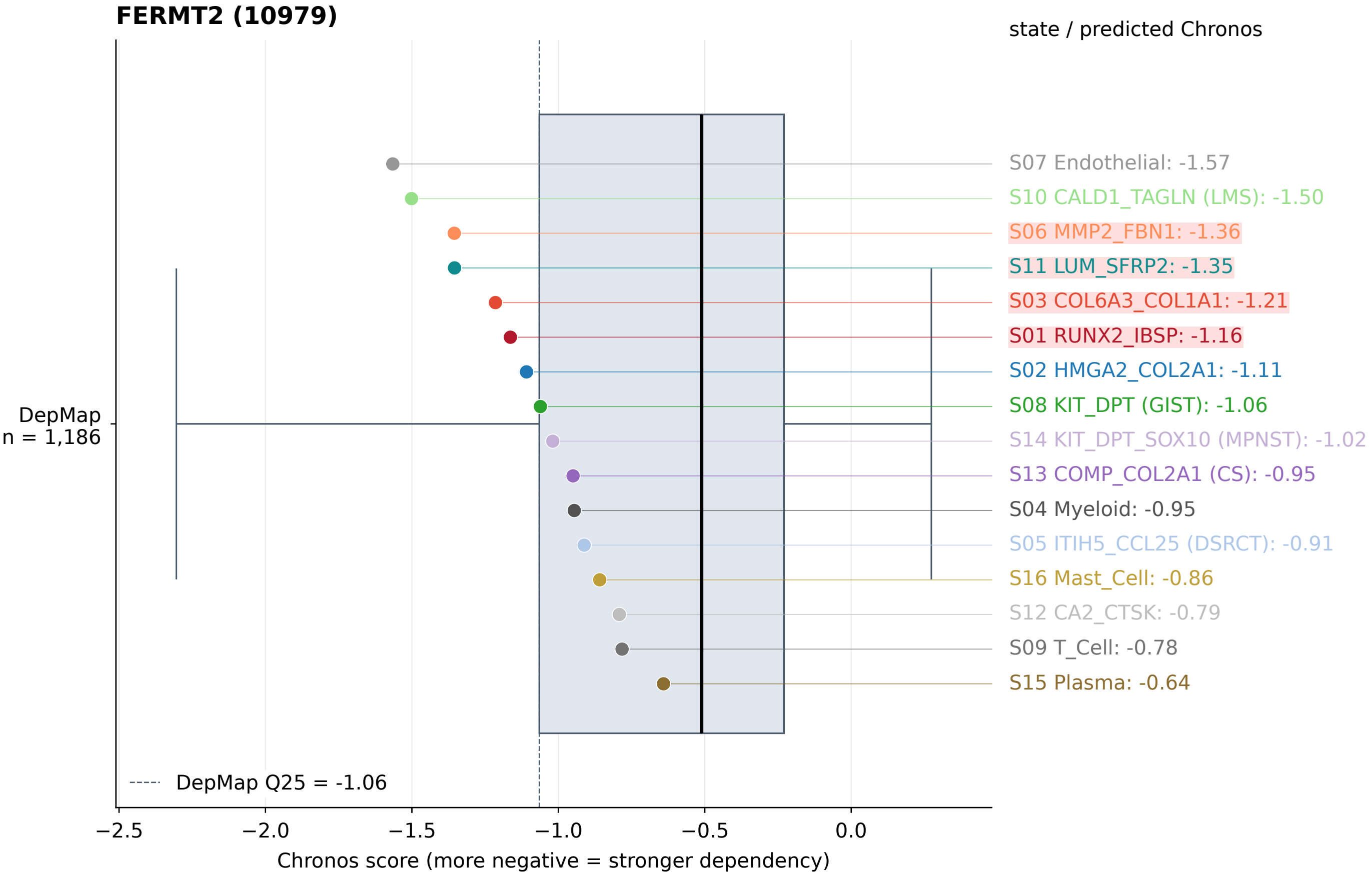

FERMT2 (10979)
state / predicted Chronos
S07 Endothelial: -1.57
S10 CALD1_TAGLN (LMS): -1.50
S06 MMP2_FBN1: -1.36
S11 LUM_SFRP2: -1.35
S03 COL6A3_COL1A1: -1.21
S01 RUNX2_IBSP: -1.16
S02 HMGA2_COL2A1: -1.11
S08 KIT_DPT (GIST): -1.06
S14 KIT_DPT_SOX10 (MPNST): -1.02
S13 COMP_COL2A1 (CS): -0.95
S04 Myeloid: -0.95
S05 ITIH5_CCL25 (DSRCT): -0.91
S16 Mast_Cell: -0.86
S12 CA2_CTSK: -0.79
S09 T_Cell: -0.78
S15 Plasma: -0.64
DepMap
n = 1,186
DepMap Q25 = -1.06
−2.5
−2.0
−1.5
−1.0
−0.5
0.0
Chronos score (more negative = stronger dependency)

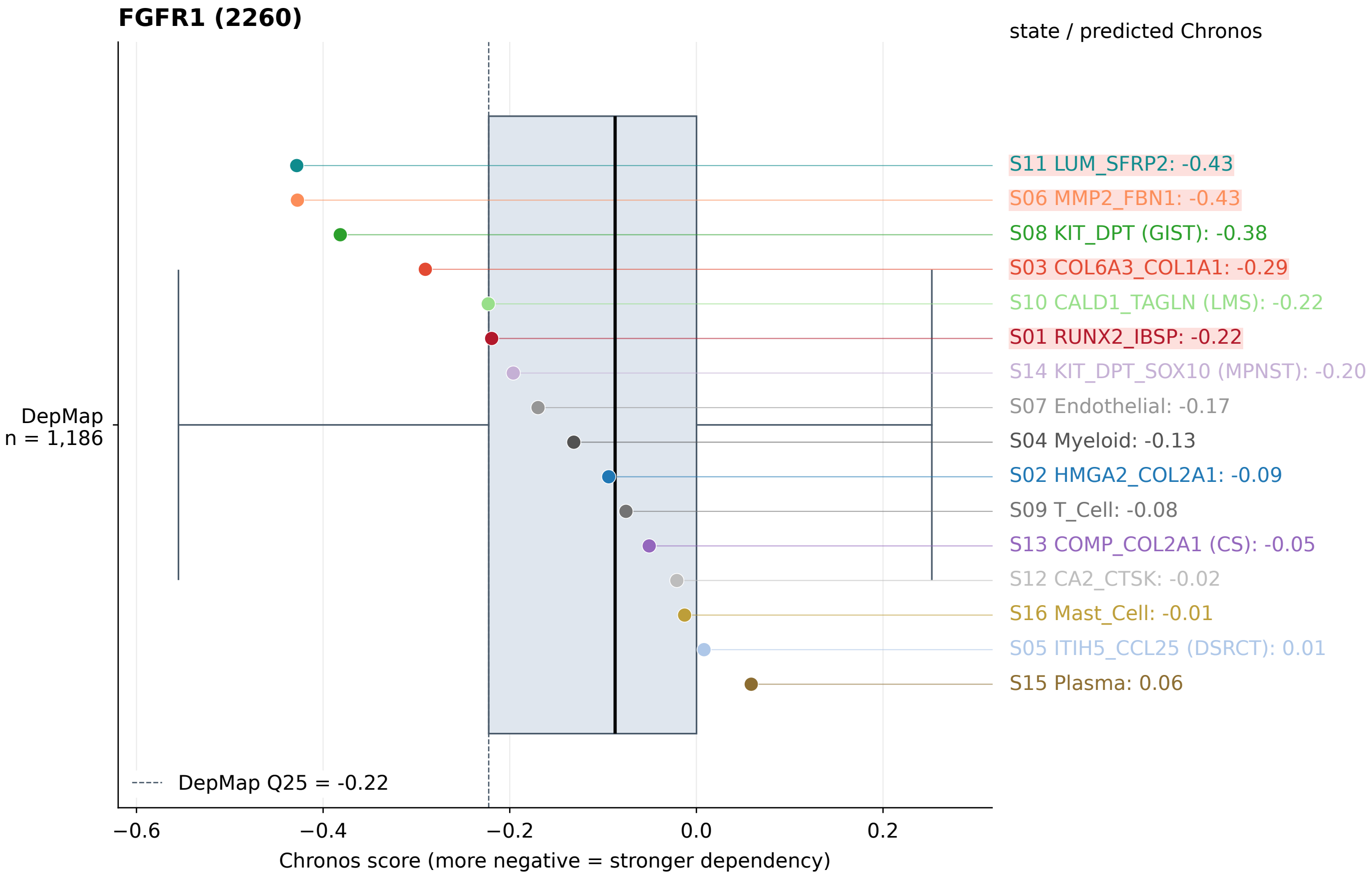

FGFR1 (2260)
state / predicted Chronos
S11 LUM_SFRP2: -0.43
S06 MMP2_FBN1: -0.43
S08 KIT_DPT (GIST): -0.38
S03 COL6A3_COL1A1: -0.29
S10 CALD1_TAGLN (LMS): -0.22
S01 RUNX2_IBSP: -0.22
S14 KIT_DPT_SOX10 (MPNST): -0.20
S07 Endothelial: -0.17
S04 Myeloid: -0.13
S02 HMGA2_COL2A1: -0.09
S09 T_Cell: -0.08
S13 COMP_COL2A1 (CS): -0.05
S12 CA2_CTSK: -0.02
S16 Mast_Cell: -0.01
S05 ITIH5_CCL25 (DSRCT): 0.01
S15 Plasma: 0.06
DepMap
n = 1,186
DepMap Q25 = -0.22
−0.6
−0.4
−0.2
0.0
0.2
Chronos score (more negative = stronger dependency)

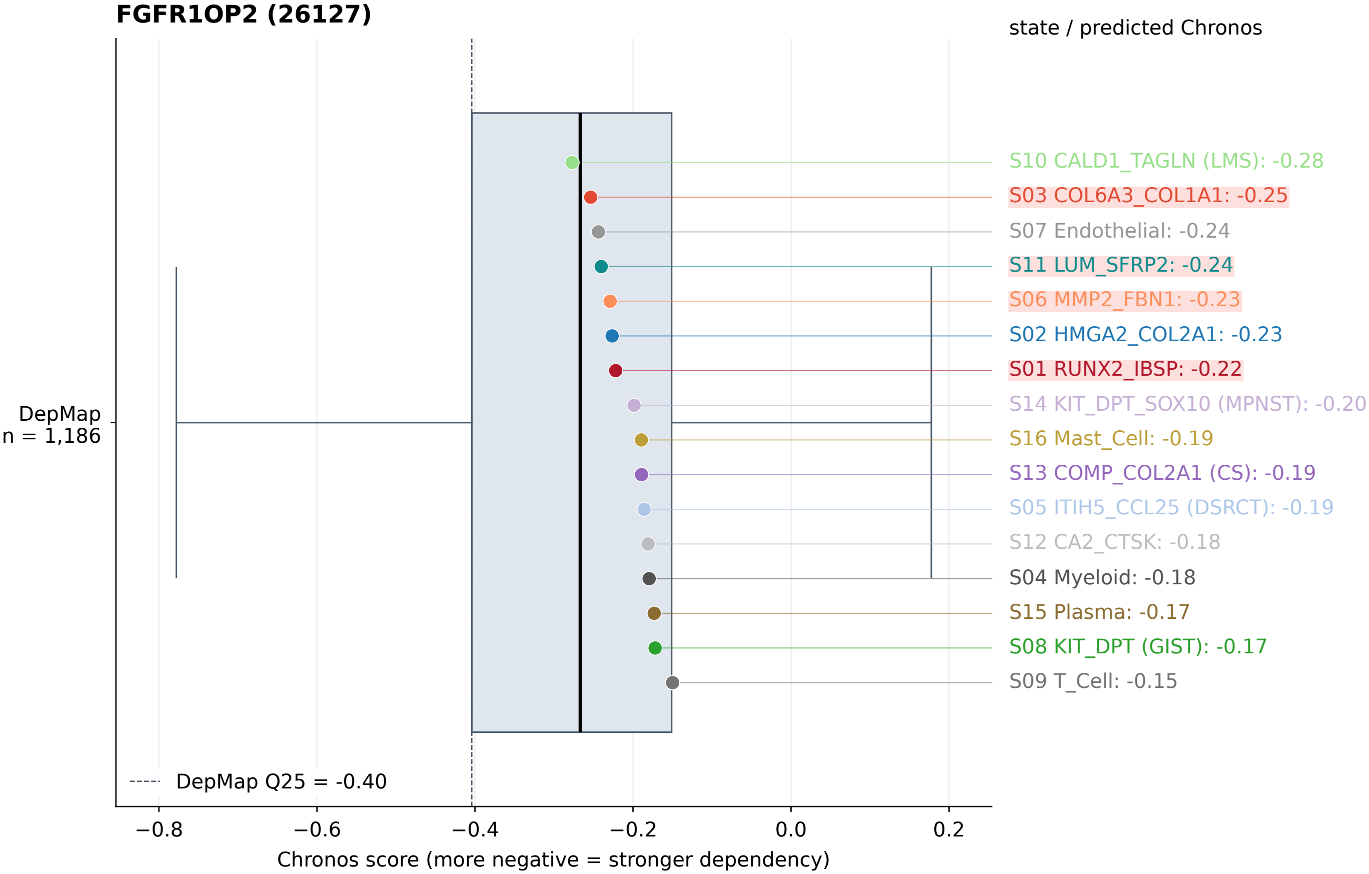

FGFR1OP2 (26127)
state / predicted Chronos
S10 CALD1_TAGLN (LMS): -0.28
S03 COL6A3_COL1A1: -0.25
S07 Endothelial: -0.24
S11 LUM_SFRP2: -0.24
S06 MMP2_FBN1: -0.23
S02 HMGA2_COL2A1: -0.23
S01 RUNX2_IBSP: -0.22
S14 KIT_DPT_SOX10 (MPNST): -0.20
S16 Mast_Cell: -0.19
S13 COMP_COL2A1 (CS): -0.19
S05 ITIH5_CCL25 (DSRCT): -0.19
S12 CA2_CTSK: -0.18
S04 Myeloid: -0.18
S15 Plasma: -0.17
S08 KIT_DPT (GIST): -0.17
S09 T_Cell: -0.15
DepMap
n = 1,186
DepMap Q25 = -0.40
−0.8
−0.6
−0.4
−0.2
0.0
0.2
Chronos score (more negative = stronger dependency)

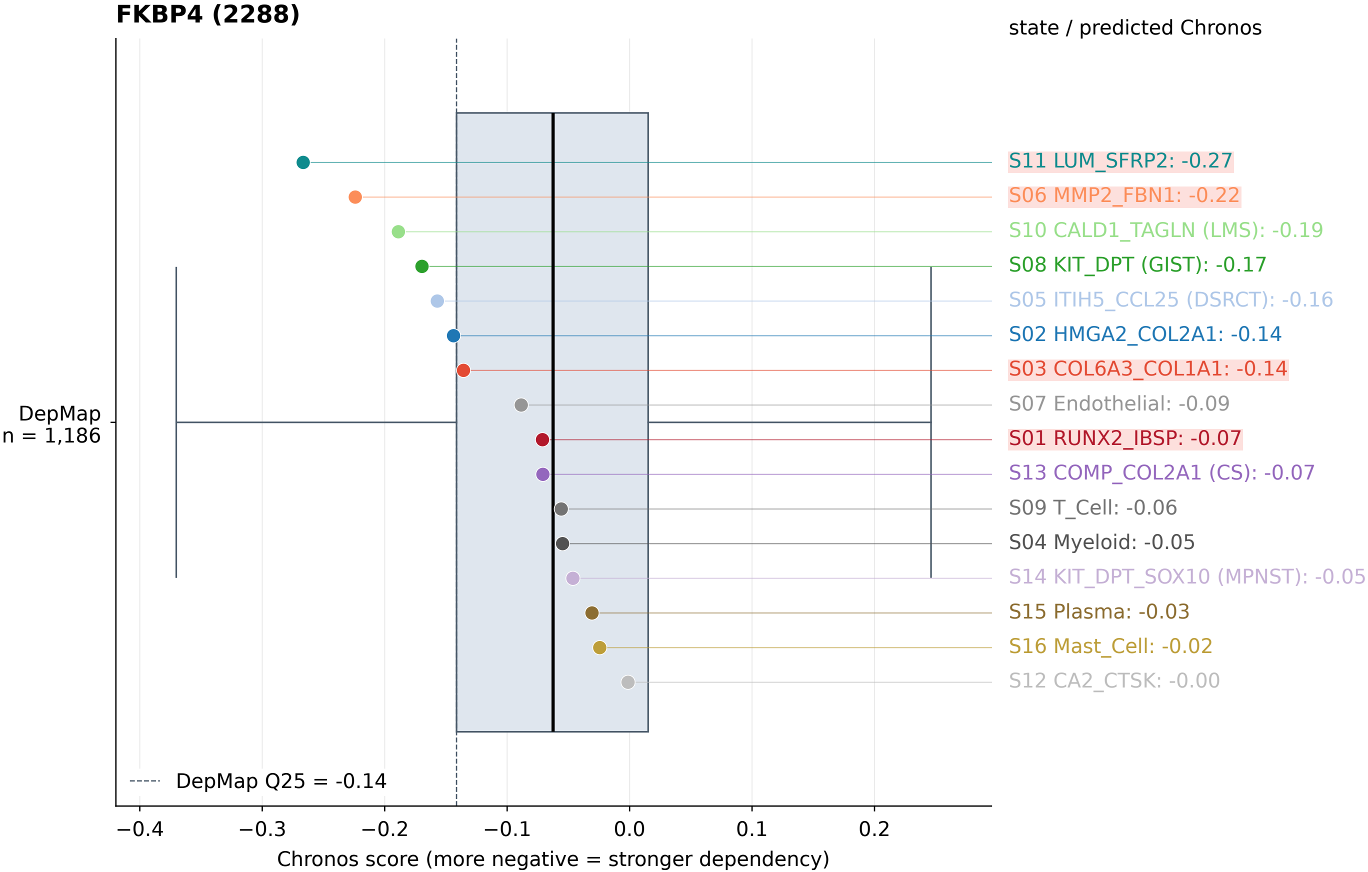

FKBP4 (2288)
state / predicted Chronos
S11 LUM_SFRP2: -0.27
S06 MMP2_FBN1: -0.22
S10 CALD1_TAGLN (LMS): -0.19
S08 KIT_DPT (GIST): -0.17
S05 ITIH5_CCL25 (DSRCT): -0.16
S02 HMGA2_COL2A1: -0.14
S03 COL6A3_COL1A1: -0.14
S07 Endothelial: -0.09
S01 RUNX2_IBSP: -0.07
S13 COMP_COL2A1 (CS): -0.07
S09 T_Cell: -0.06
S04 Myeloid: -0.05
S14 KIT_DPT_SOX10 (MPNST): -0.05
S15 Plasma: -0.03
S16 Mast_Cell: -0.02
S12 CA2_CTSK: -0.00
DepMap
n = 1,186
DepMap Q25 = -0.14
−0.4 −0.3 −0.2 −0.1 0.0 0.1 0.2
Chronos score (more negative = stronger dependency)

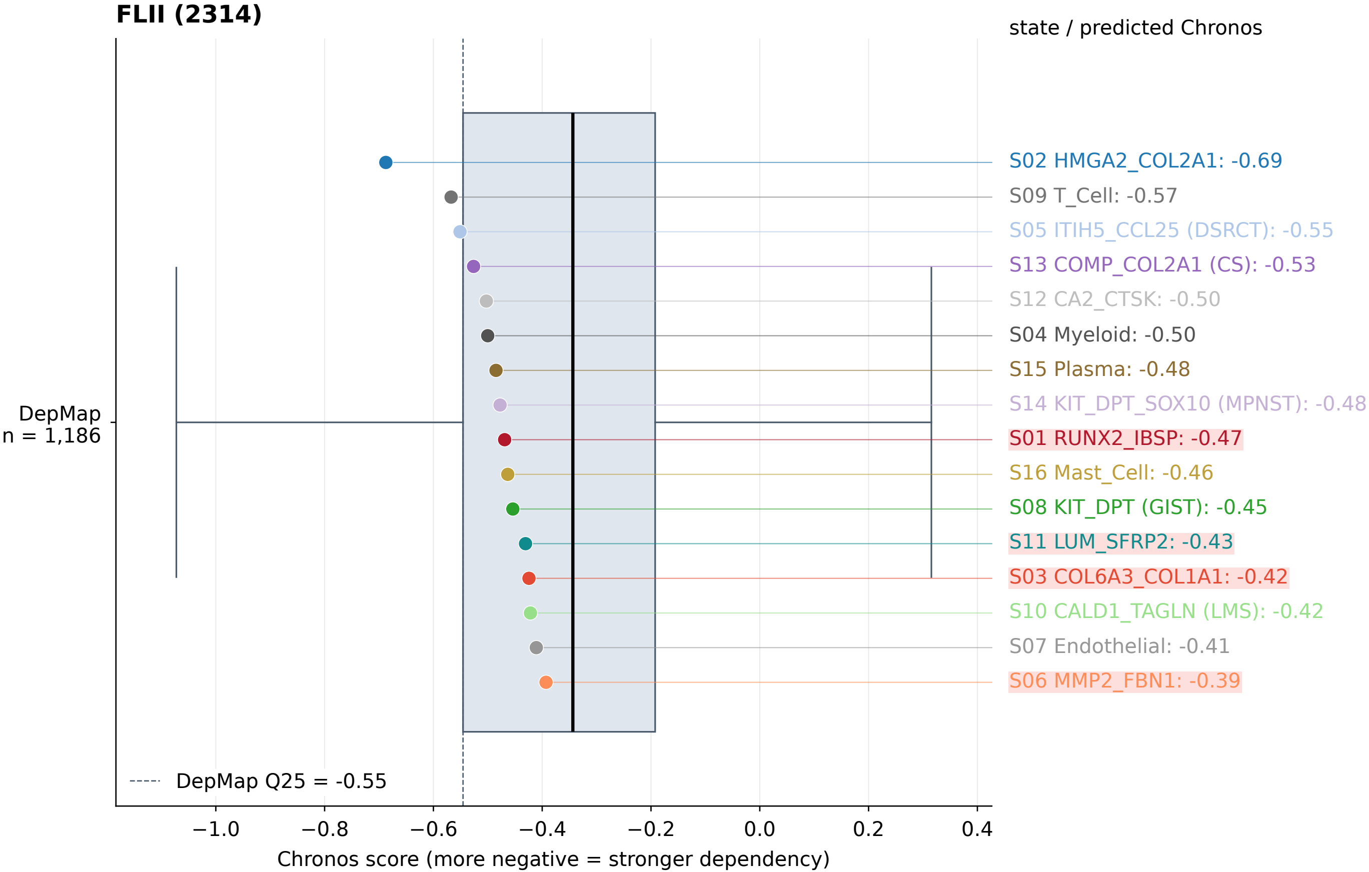

FLII (2314)
state / predicted Chronos
S02 HMGA2_COL2A1: -0.69
S09 T_Cell: -0.57
S05 ITIH5_CCL25 (DSRCT): -0.55
S13 COMP_COL2A1 (CS): -0.53
S12 CA2_CTSK: -0.50
S04 Myeloid: -0.50
S15 Plasma: -0.48
S14 KIT_DPT_SOX10 (MPNST): -0.48
S01 RUNX2_IBSP: -0.47
S16 Mast_Cell: -0.46
S08 KIT_DPT (GIST): -0.45
S11 LUM_SFRP2: -0.43
S03 COL6A3_COL1A1: -0.42
S10 CALD1_TAGLN (LMS): -0.42
S07 Endothelial: -0.41
S06 MMP2_FBN1: -0.39
DepMap
n = 1,186
DepMap Q25 = -0.55
−1.0 −0.8 −0.6 −0.4 −0.2 0.0 0.2 0.4
Chronos score (more negative = stronger dependency)

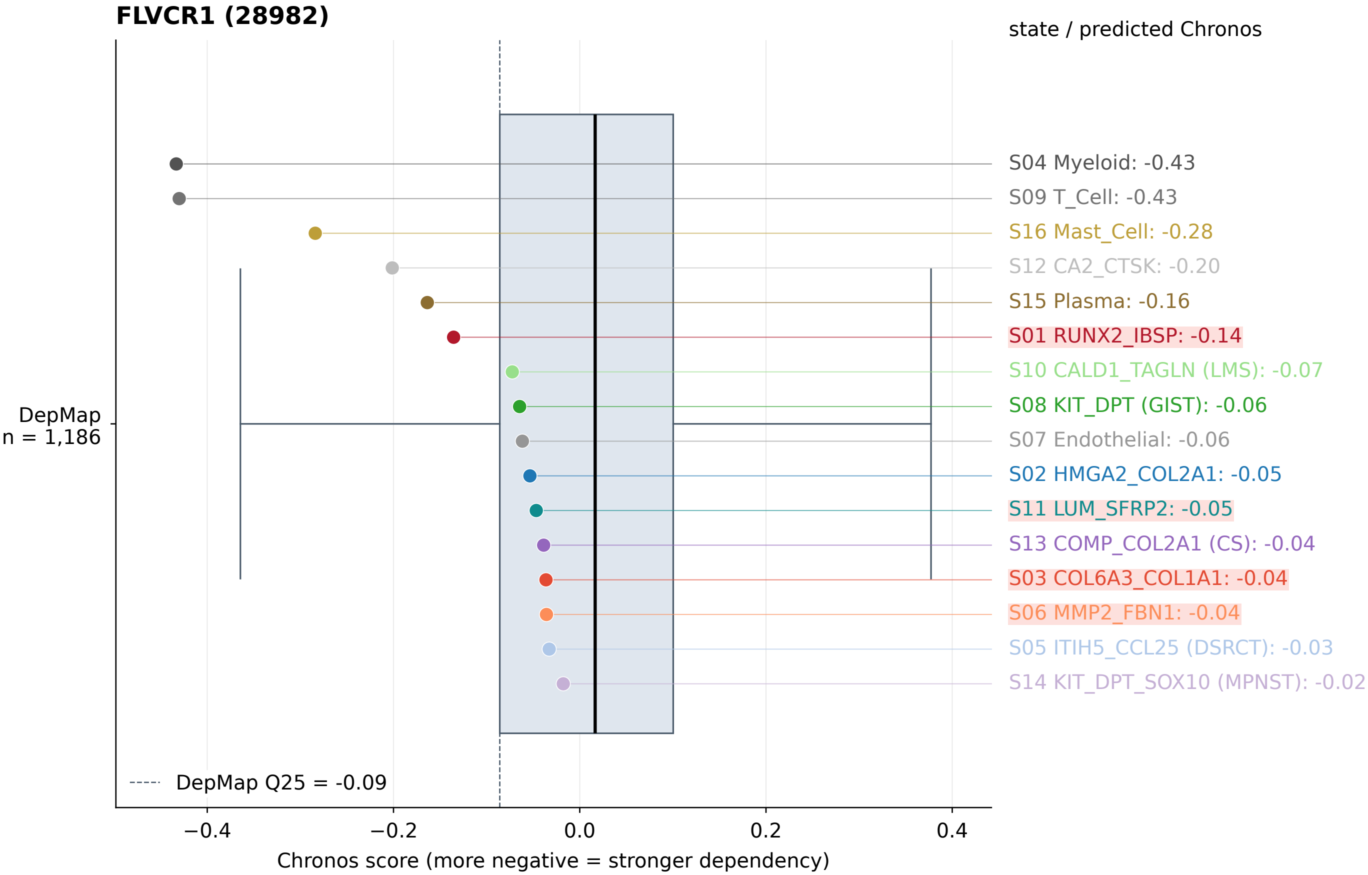

FLVCR1 (28982)
state / predicted Chronos
S04 Myeloid: -0.43
S09 T_Cell: -0.43
S16 Mast_Cell: -0.28
S12 CA2_CTSK: -0.20
S15 Plasma: -0.16
S01 RUNX2_IBSP: -0.14
S10 CALD1_TAGLN (LMS): -0.07
S08 KIT_DPT (GIST): -0.06
S07 Endothelial: -0.06
S02 HMGA2_COL2A1: -0.05
S11 LUM_SFRP2: -0.05
S13 COMP_COL2A1 (CS): -0.04
S03 COL6A3_COL1A1: -0.04
S06 MMP2_FBN1: -0.04
S05 ITIH5_CCL25 (DSRCT): -0.03
S14 KIT_DPT_SOX10 (MPNST): -0.02
DepMap
n = 1,186
DepMap Q25 = -0.09
−0.4
−0.2
0.0
0.2
0.4
Chronos score (more negative = stronger dependency)

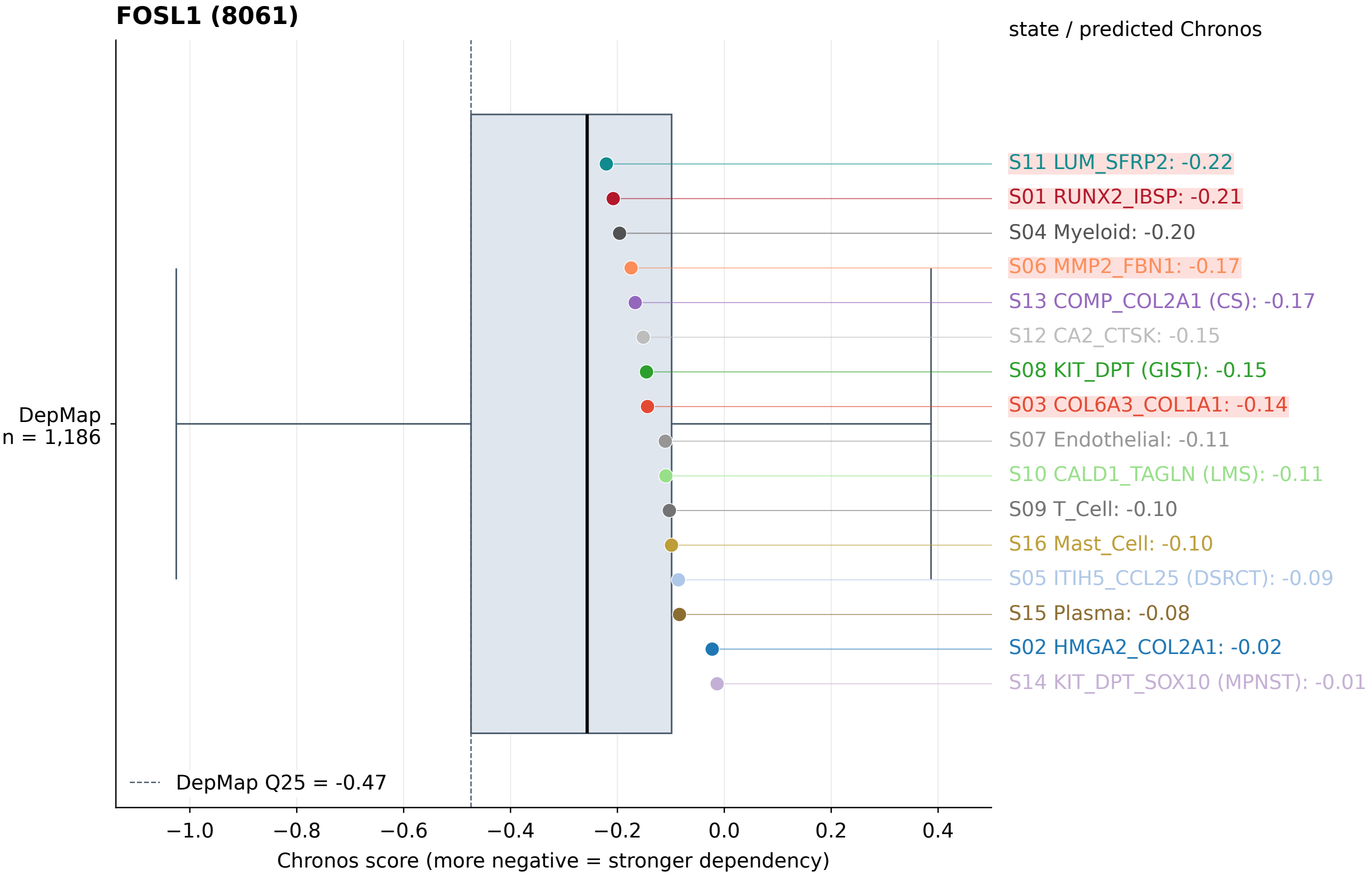

FOSL1 (8061)
state / predicted Chronos
S11 LUM_SFRP2: -0.22
S01 RUNX2_IBSP: -0.21
S04 Myeloid: -0.20
S06 MMP2_FBN1: -0.17
S13 COMP_COL2A1 (CS): -0.17
S12 CA2_CTSK: -0.15
S08 KIT_DPT (GIST): -0.15
S03 COL6A3_COL1A1: -0.14
S07 Endothelial: -0.11
S10 CALD1_TAGLN (LMS): -0.11
S09 T_Cell: -0.10
S16 Mast_Cell: -0.10
S05 ITIH5_CCL25 (DSRCT): -0.09
S15 Plasma: -0.08
S02 HMGA2_COL2A1: -0.02
S14 KIT_DPT_SOX10 (MPNST): -0.01
DepMap
n = 1,186
DepMap Q25 = -0.47
−1.0 −0.8 −0.6 −0.4 −0.2 0.0 0.2 0.4
Chronos score (more negative = stronger dependency)

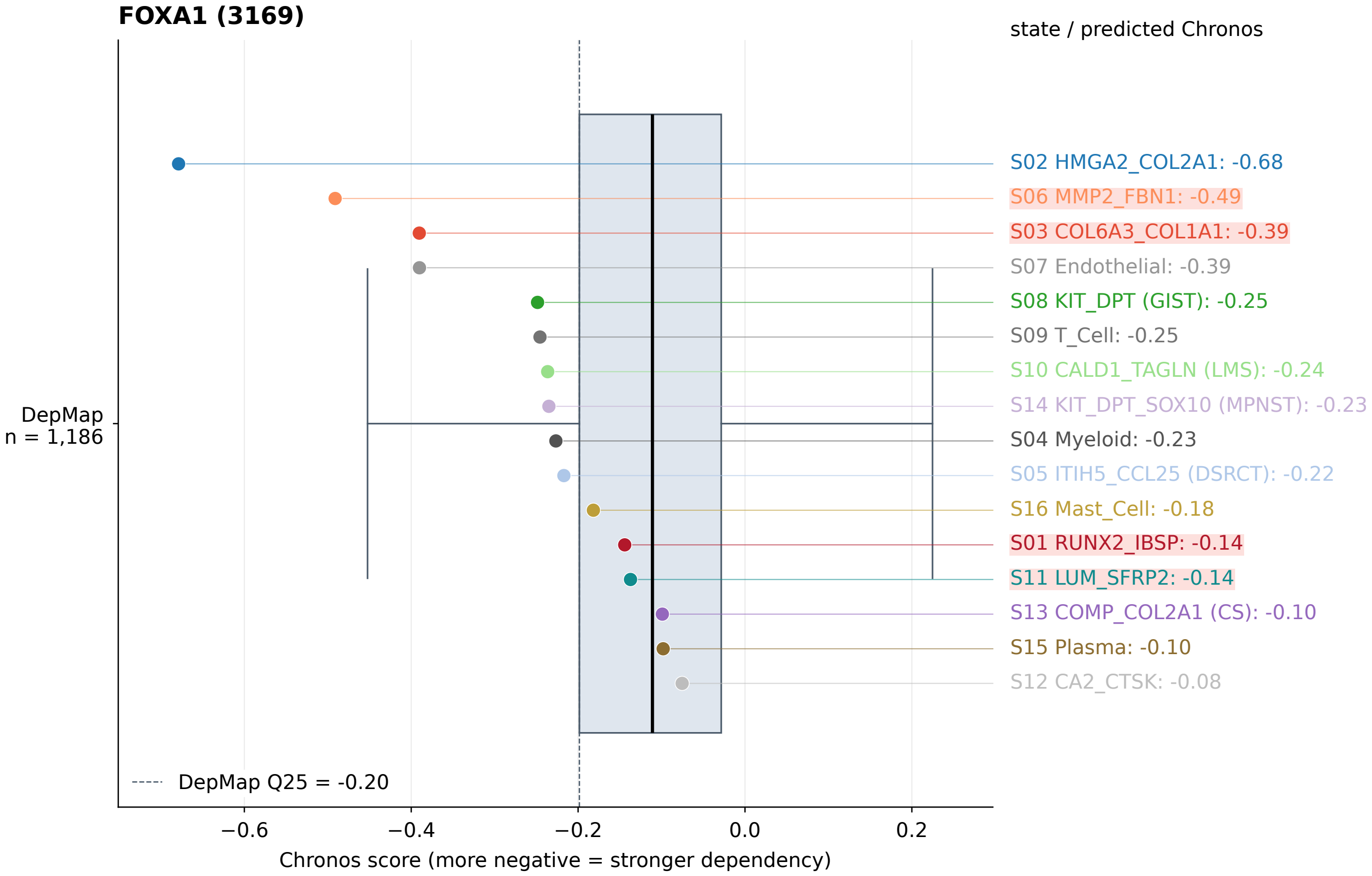

FOXA1 (3169)
state / predicted Chronos
S02 HMGA2_COL2A1: -0.68
S06 MMP2_FBN1: -0.49
S03 COL6A3_COL1A1: -0.39
S07 Endothelial: -0.39
S08 KIT_DPT (GIST): -0.25
S09 T_Cell: -0.25
S10 CALD1_TAGLN (LMS): -0.24
S14 KIT_DPT_SOX10 (MPNST): -0.23
S04 Myeloid: -0.23
S05 ITIH5_CCL25 (DSRCT): -0.22
S16 Mast_Cell: -0.18
S01 RUNX2_IBSP: -0.14
S11 LUM_SFRP2: -0.14
S13 COMP_COL2A1 (CS): -0.10
S15 Plasma: -0.10
S12 CA2_CTSK: -0.08
DepMap
n = 1,186
DepMap Q25 = -0.20
−0.6
−0.4
−0.2
0.0
0.2
Chronos score (more negative = stronger dependency)

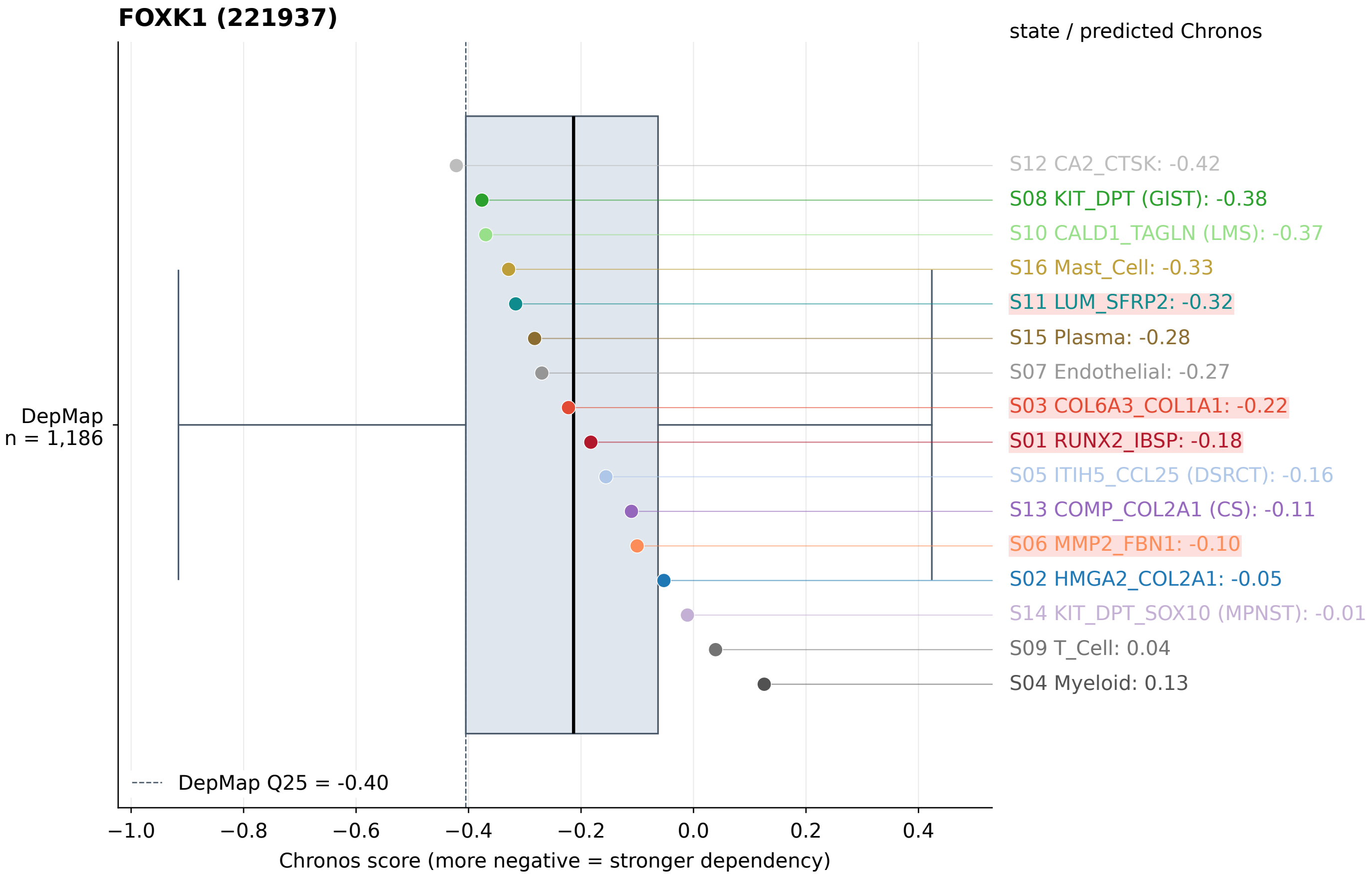

FOXK1 (221937)
state / predicted Chronos
S12 CA2_CTSK: -0.42
S08 KIT_DPT (GIST): -0.38
S10 CALD1_TAGLN (LMS): -0.37
S16 Mast_Cell: -0.33
S11 LUM_SFRP2: -0.32
S15 Plasma: -0.28
S07 Endothelial: -0.27
S03 COL6A3_COL1A1: -0.22
S01 RUNX2_IBSP: -0.18
S05 ITIH5_CCL25 (DSRCT): -0.16
S13 COMP_COL2A1 (CS): -0.11
S06 MMP2_FBN1: -0.10
S02 HMGA2_COL2A1: -0.05
S14 KIT_DPT_SOX10 (MPNST): -0.01
S09 T_Cell: 0.04
S04 Myeloid: 0.13
DepMap
n = 1,186
DepMap Q25 = -0.40
−1.0 −0.8 −0.6 −0.4 −0.2 0.0 0.2 0.4
Chronos score (more negative = stronger dependency)

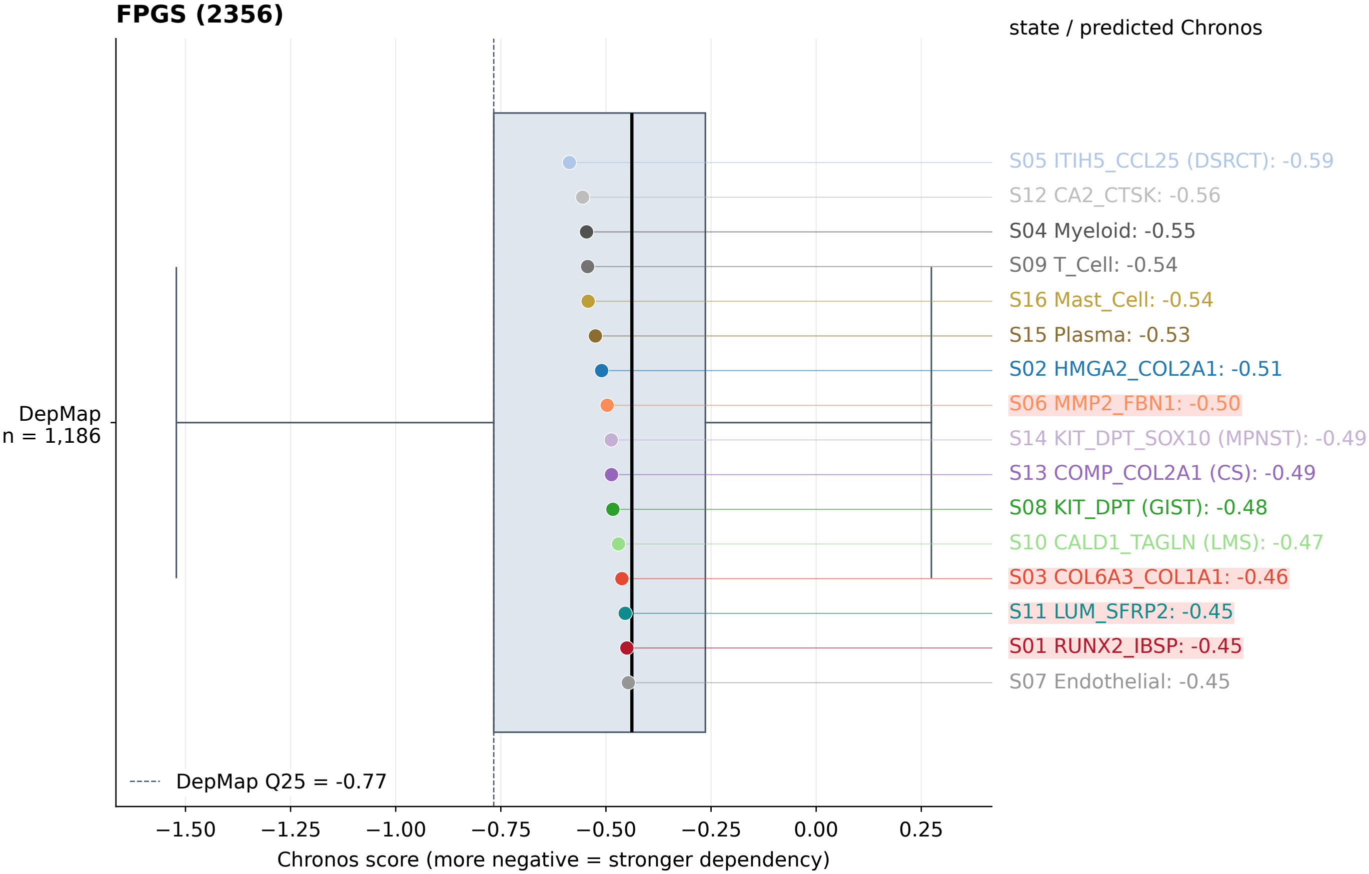

FPGS (2356)
state / predicted Chronos
S05 ITIH5_CCL25 (DSRCT): -0.59
S12 CA2_CTSK: -0.56
S04 Myeloid: -0.55
S09 T_Cell: -0.54
S16 Mast_Cell: -0.54
S15 Plasma: -0.53
S02 HMGA2_COL2A1: -0.51
S06 MMP2_FBN1: -0.50
S14 KIT_DPT_SOX10 (MPNST): -0.49
S13 COMP_COL2A1 (CS): -0.49
S08 KIT_DPT (GIST): -0.48
S10 CALD1_TAGLN (LMS): -0.47
S03 COL6A3_COL1A1: -0.46
S11 LUM_SFRP2: -0.45
S01 RUNX2_IBSP: -0.45
S07 Endothelial: -0.45
DepMap
n = 1,186
DepMap Q25 = -0.77
−1.50 −1.25 −1.00 −0.75 −0.50 −0.25 0.00 0.25
Chronos score (more negative = stronger dependency)

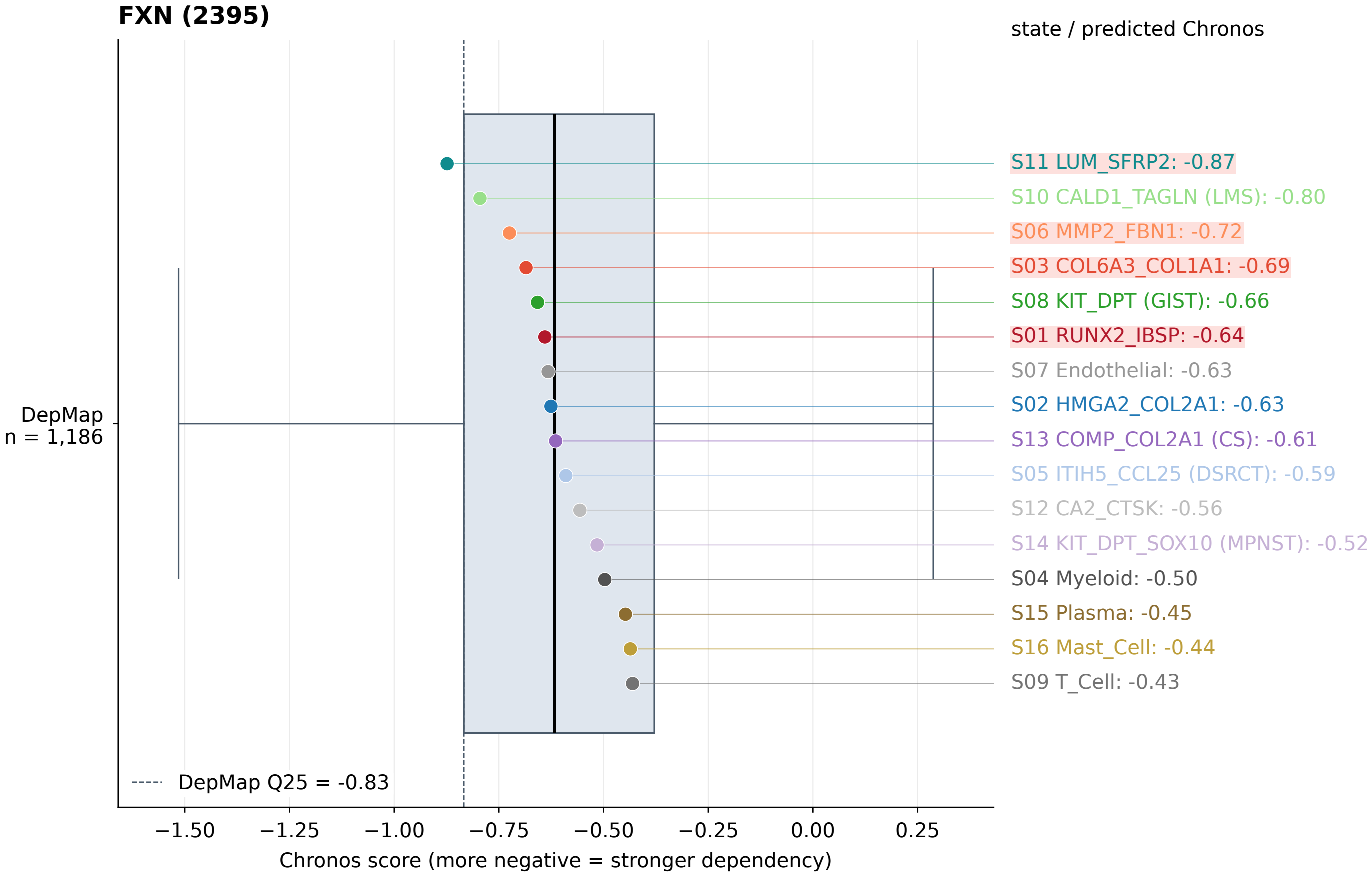

FXN (2395)
state / predicted Chronos
S11 LUM_SFRP2: -0.87
S10 CALD1_TAGLN (LMS): -0.80
S06 MMP2_FBN1: -0.72
S03 COL6A3_COL1A1: -0.69
S08 KIT_DPT (GIST): -0.66
S01 RUNX2_IBSP: -0.64
S07 Endothelial: -0.63
S02 HMGA2_COL2A1: -0.63
S13 COMP_COL2A1 (CS): -0.61
S05 ITIH5_CCL25 (DSRCT): -0.59
S12 CA2_CTSK: -0.56
S14 KIT_DPT_SOX10 (MPNST): -0.52
S04 Myeloid: -0.50
S15 Plasma: -0.45
S16 Mast_Cell: -0.44
S09 T_Cell: -0.43
DepMap
n = 1,186
DepMap Q25 = -0.83
−1.50
−1.25
−1.00
−0.75
−0.50
−0.25
0.00
0.25
Chronos score (more negative = stronger dependency)

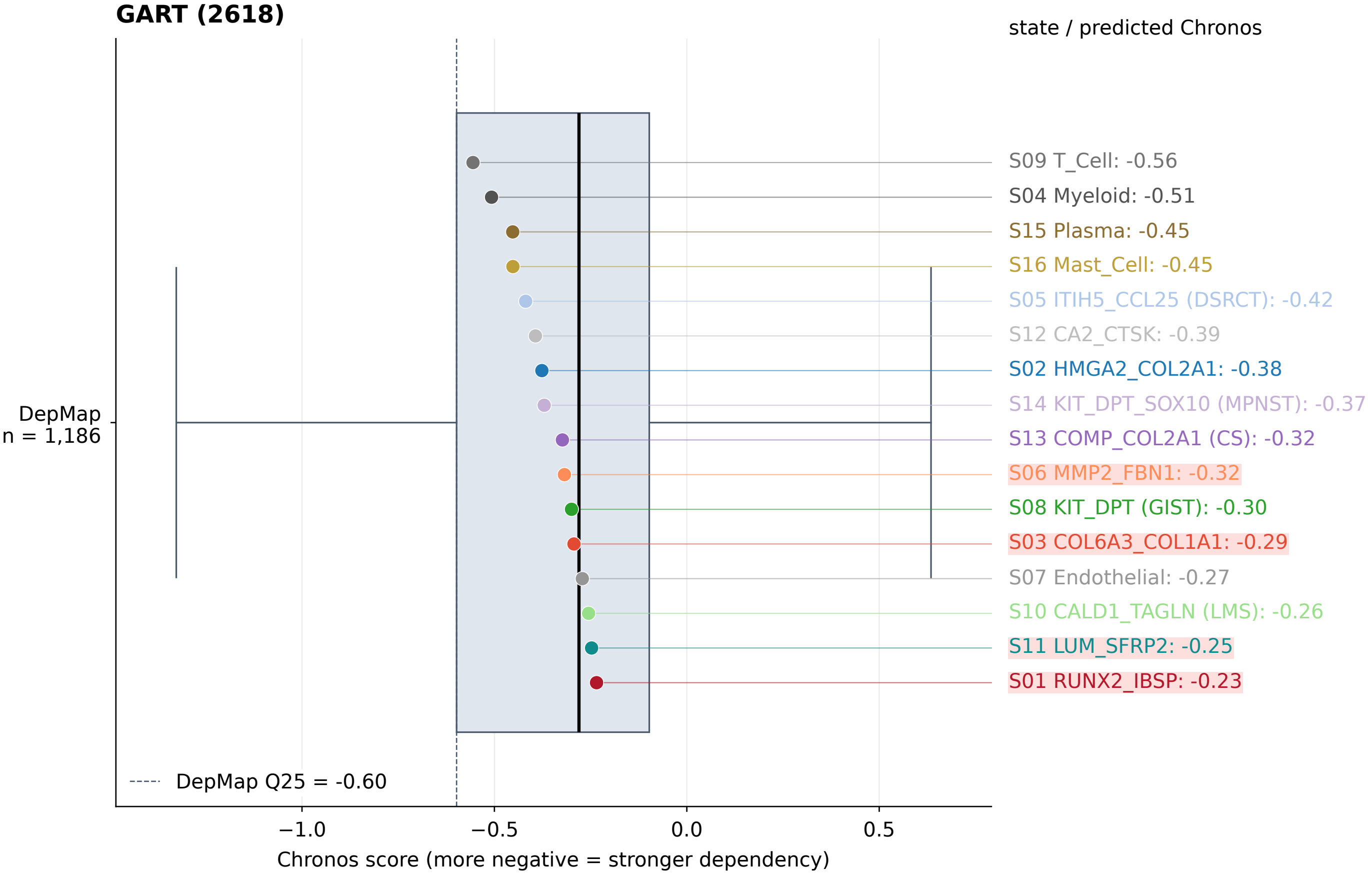

GART (2618)
state / predicted Chronos
S09 T_Cell: -0.56
S04 Myeloid: -0.51
S15 Plasma: -0.45
S16 Mast_Cell: -0.45
S05 ITIH5_CCL25 (DSRCT): -0.42
S12 CA2_CTSK: -0.39
S02 HMGA2_COL2A1: -0.38
S14 KIT_DPT_SOX10 (MPNST): -0.37
S13 COMP_COL2A1 (CS): -0.32
S06 MMP2_FBN1: -0.32
S08 KIT_DPT (GIST): -0.30
S03 COL6A3_COL1A1: -0.29
S07 Endothelial: -0.27
S10 CALD1_TAGLN (LMS): -0.26
S11 LUM_SFRP2: -0.25
S01 RUNX2_IBSP: -0.23
DepMap
n = 1,186
DepMap Q25 = -0.60
−1.0
−0.5
0.0
0.5
Chronos score (more negative = stronger dependency)

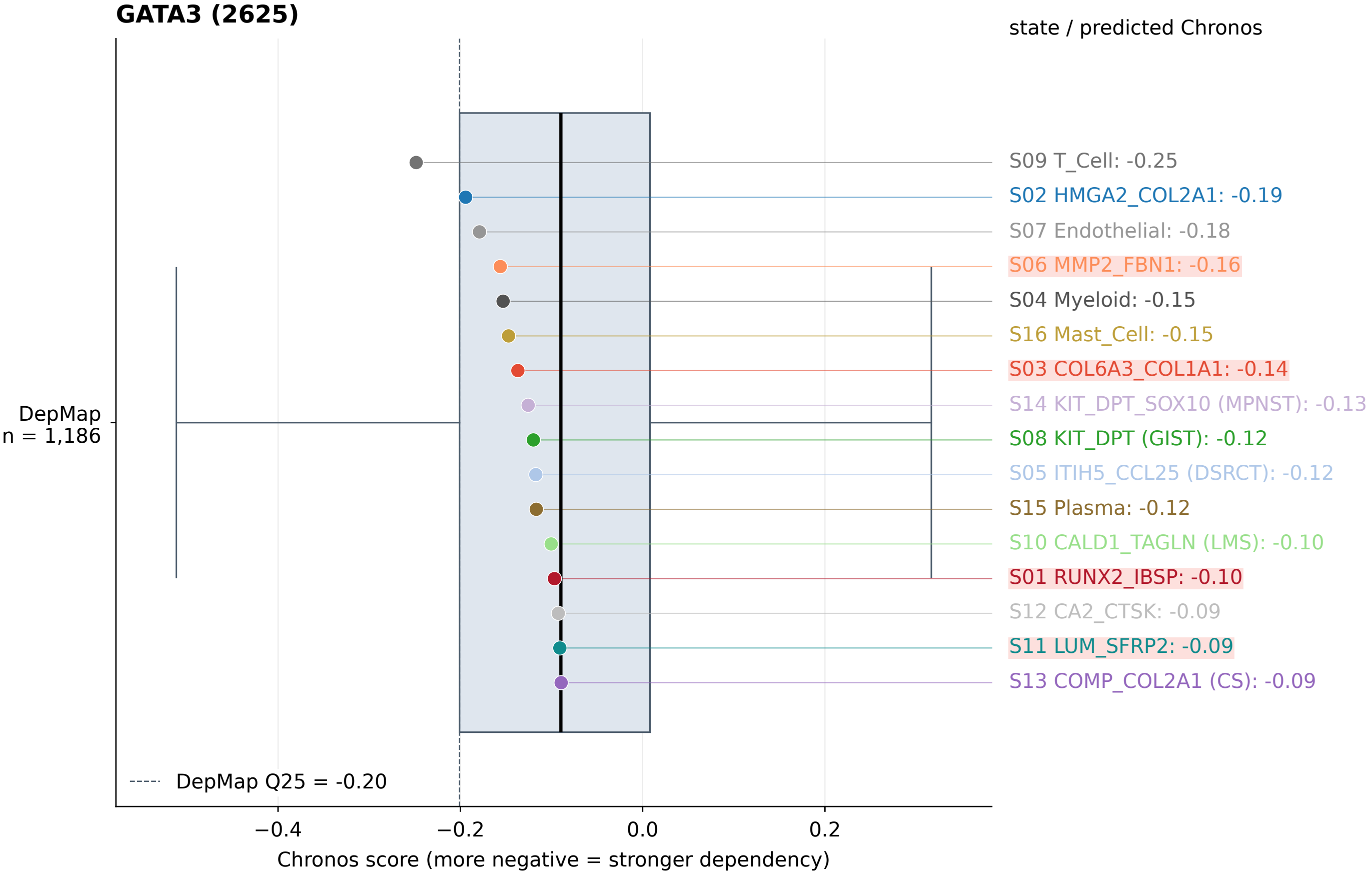

GATA3 (2625)
state / predicted Chronos
S09 T_Cell: -0.25
S02 HMGA2_COL2A1: -0.19
S07 Endothelial: -0.18
S06 MMP2_FBN1: -0.16
S04 Myeloid: -0.15
S16 Mast_Cell: -0.15
S03 COL6A3_COL1A1: -0.14
S14 KIT_DPT_SOX10 (MPNST): -0.13
S08 KIT_DPT (GIST): -0.12
S05 ITIH5_CCL25 (DSRCT): -0.12
S15 Plasma: -0.12
S10 CALD1_TAGLN (LMS): -0.10
S01 RUNX2_IBSP: -0.10
S12 CA2_CTSK: -0.09
S11 LUM_SFRP2: -0.09
S13 COMP_COL2A1 (CS): -0.09
DepMap
n = 1,186
DepMap Q25 = -0.20
−0.4
−0.2
0.0
0.2
Chronos score (more negative = stronger dependency)

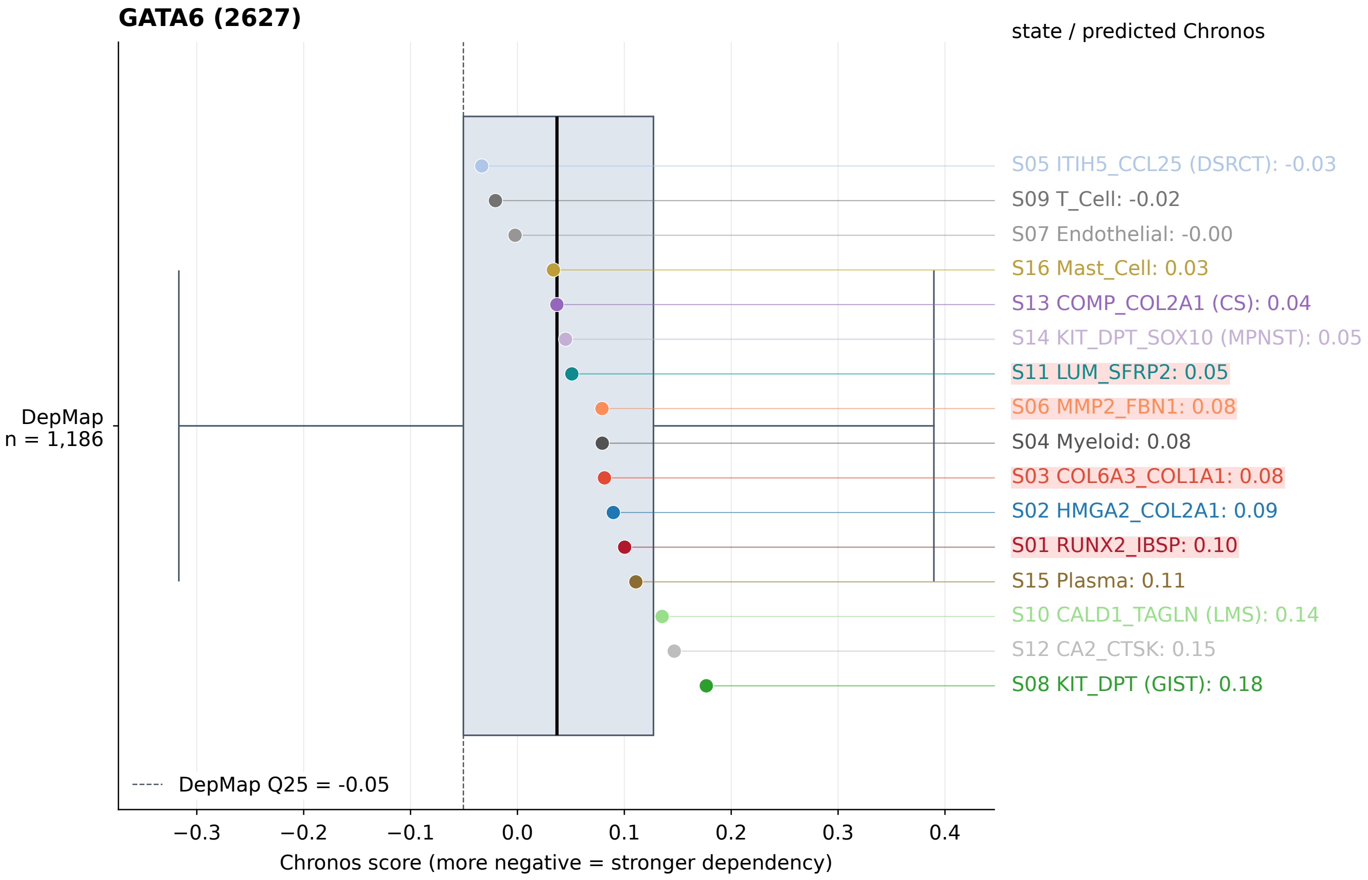

GATA6 (2627)
state / predicted Chronos
S05 ITIH5_CCL25 (DSRCT): -0.03
S09 T_Cell: -0.02
S07 Endothelial: -0.00
S16 Mast_Cell: 0.03
S13 COMP_COL2A1 (CS): 0.04
S14 KIT_DPT_SOX10 (MPNST): 0.05
S11 LUM_SFRP2: 0.05
S06 MMP2_FBN1: 0.08
S04 Myeloid: 0.08
S03 COL6A3_COL1A1: 0.08
S02 HMGA2_COL2A1: 0.09
S01 RUNX2_IBSP: 0.10
S15 Plasma: 0.11
S10 CALD1_TAGLN (LMS): 0.14
S12 CA2_CTSK: 0.15
S08 KIT_DPT (GIST): 0.18
DepMap
n = 1,186
DepMap Q25 = -0.05
−0.3
−0.2
−0.1
0.0
0.1
0.2
0.3
0.4
Chronos score (more negative = stronger dependency)

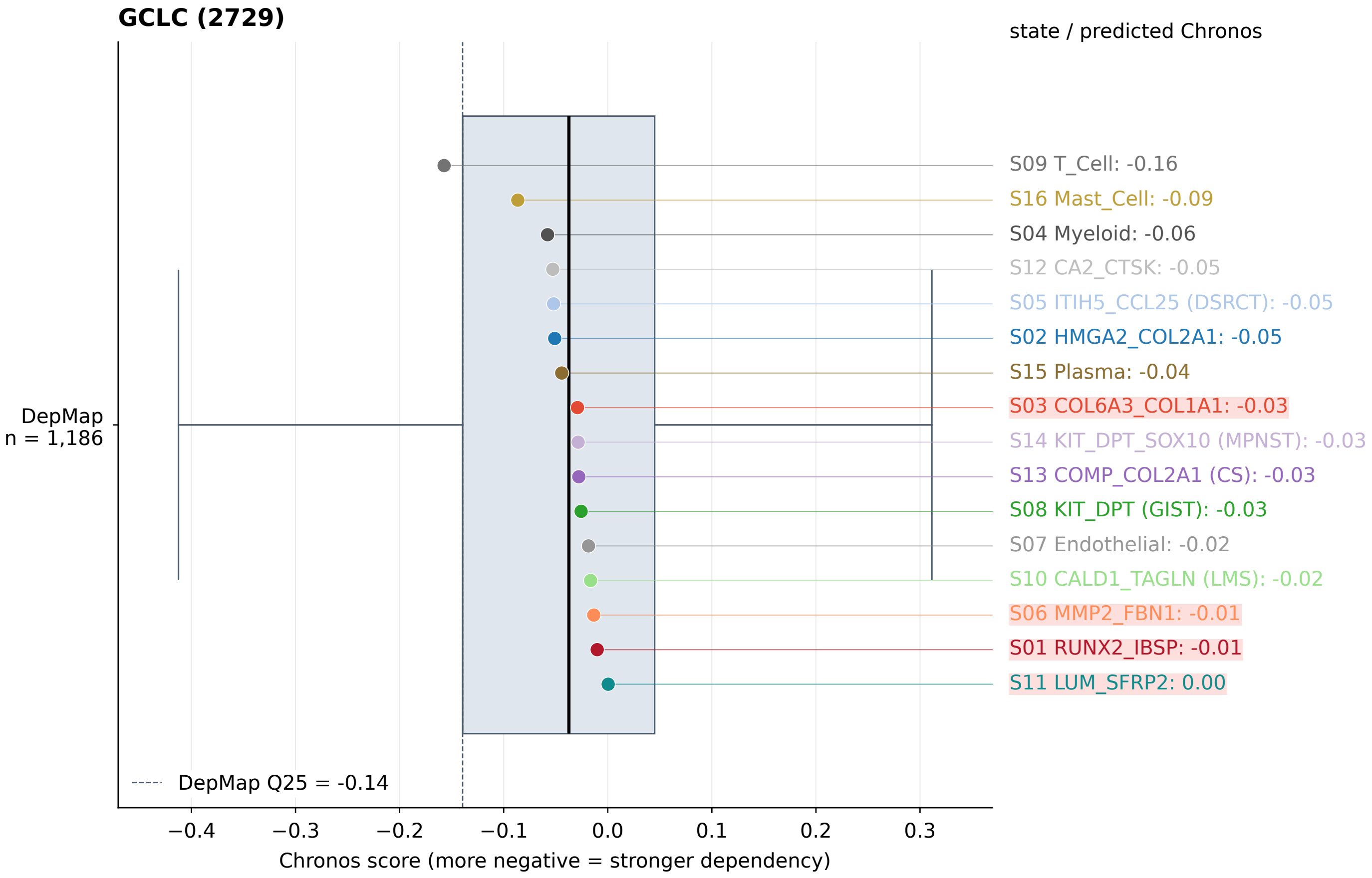

GCLC (2729)
state / predicted Chronos
S09 T_Cell: -0.16
S16 Mast_Cell: -0.09
S04 Myeloid: -0.06
S12 CA2_CTSK: -0.05
S05 ITIH5_CCL25 (DSRCT): -0.05
S02 HMGA2_COL2A1: -0.05
S15 Plasma: -0.04
S03 COL6A3_COL1A1: -0.03
S14 KIT_DPT_SOX10 (MPNST): -0.03
S13 COMP_COL2A1 (CS): -0.03
S08 KIT_DPT (GIST): -0.03
S07 Endothelial: -0.02
S10 CALD1_TAGLN (LMS): -0.02
S06 MMP2_FBN1: -0.01
S01 RUNX2_IBSP: -0.01
S11 LUM_SFRP2: 0.00
DepMap
n = 1,186
DepMap Q25 = -0.14
−0.4 −0.3 −0.2 −0.1 0.0 0.1 0.2 0.3
Chronos score (more negative = stronger dependency)

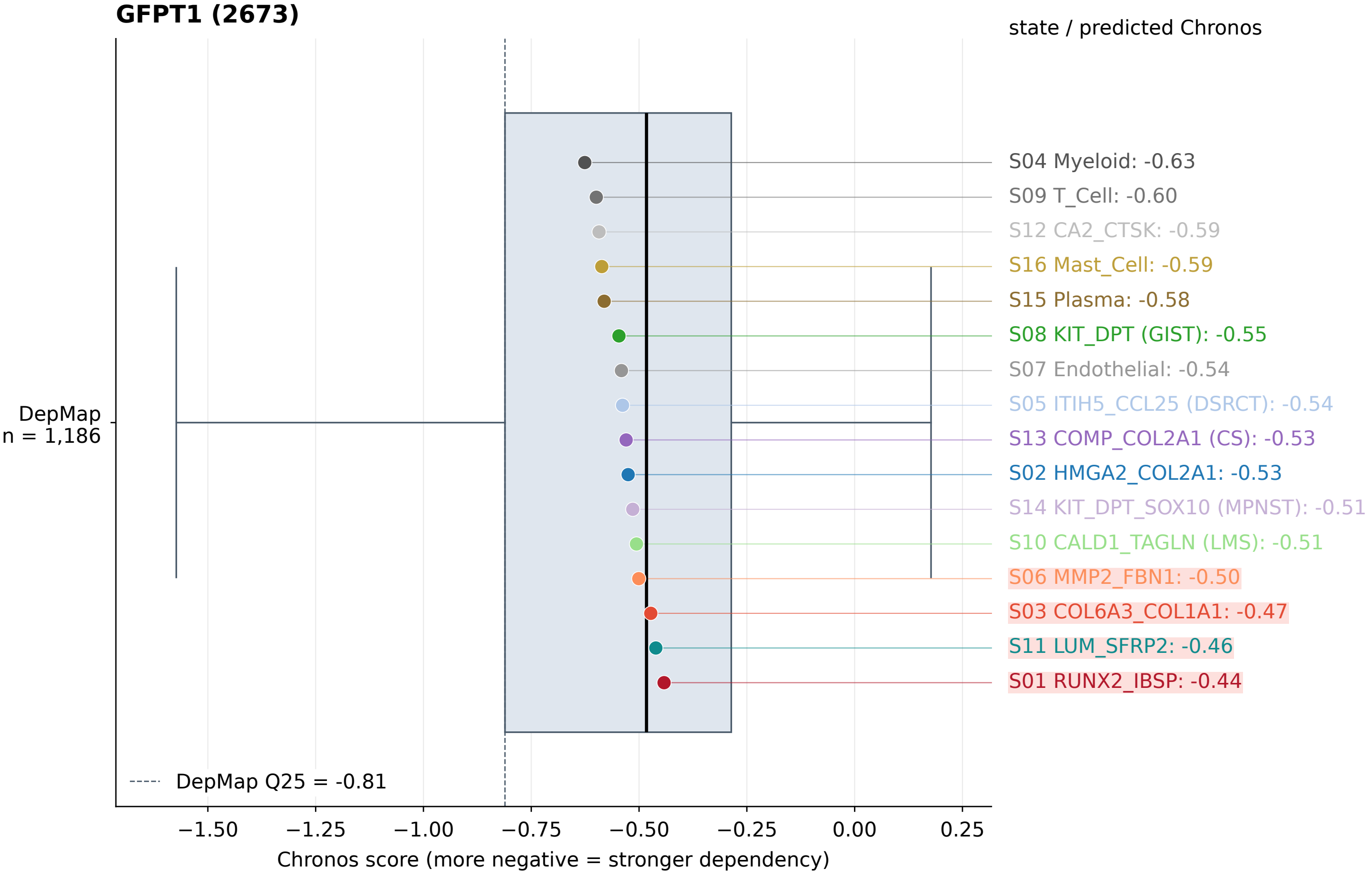

GFPT1 (2673)
state / predicted Chronos
S04 Myeloid: -0.63
S09 T_Cell: -0.60
S12 CA2_CTSK: -0.59
S16 Mast_Cell: -0.59
S15 Plasma: -0.58
S08 KIT_DPT (GIST): -0.55
S07 Endothelial: -0.54
S05 ITIH5_CCL25 (DSRCT): -0.54
S13 COMP_COL2A1 (CS): -0.53
S02 HMGA2_COL2A1: -0.53
S14 KIT_DPT_SOX10 (MPNST): -0.51
S10 CALD1_TAGLN (LMS): -0.51
S06 MMP2_FBN1: -0.50
S03 COL6A3_COL1A1: -0.47
S11 LUM_SFRP2: -0.46
S01 RUNX2_IBSP: -0.44
DepMap
n = 1,186
DepMap Q25 = -0.81
−1.50 −1.25 −1.00 −0.75 −0.50 −0.25 0.00 0.25
Chronos score (more negative = stronger dependency)

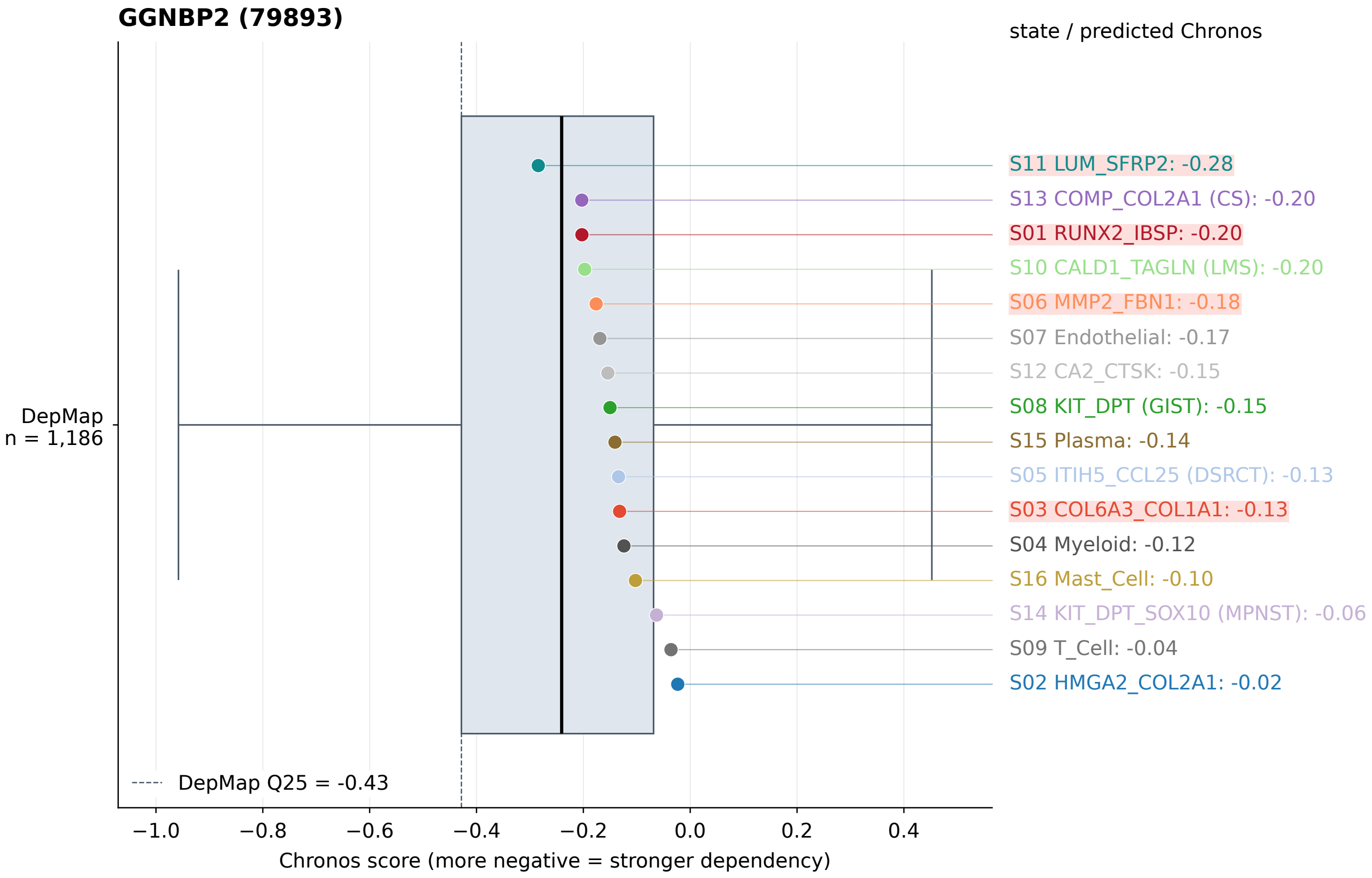

GGNBP2 (79893)
state / predicted Chronos
S11 LUM_SFRP2: -0.28
S13 COMP_COL2A1 (CS): -0.20
S01 RUNX2_IBSP: -0.20
S10 CALD1_TAGLN (LMS): -0.20
S06 MMP2_FBN1: -0.18
S07 Endothelial: -0.17
S12 CA2_CTSK: -0.15
S08 KIT_DPT (GIST): -0.15
S15 Plasma: -0.14
S05 ITIH5_CCL25 (DSRCT): -0.13
S03 COL6A3_COL1A1: -0.13
S04 Myeloid: -0.12
S16 Mast_Cell: -0.10
S14 KIT_DPT_SOX10 (MPNST): -0.06
S09 T_Cell: -0.04
S02 HMGA2_COL2A1: -0.02
DepMap
n = 1,186
DepMap Q25 = -0.43
−1.0 −0.8 −0.6 −0.4 −0.2 0.0 0.2 0.4
Chronos score (more negative = stronger dependency)

### GGPS1 (9453)

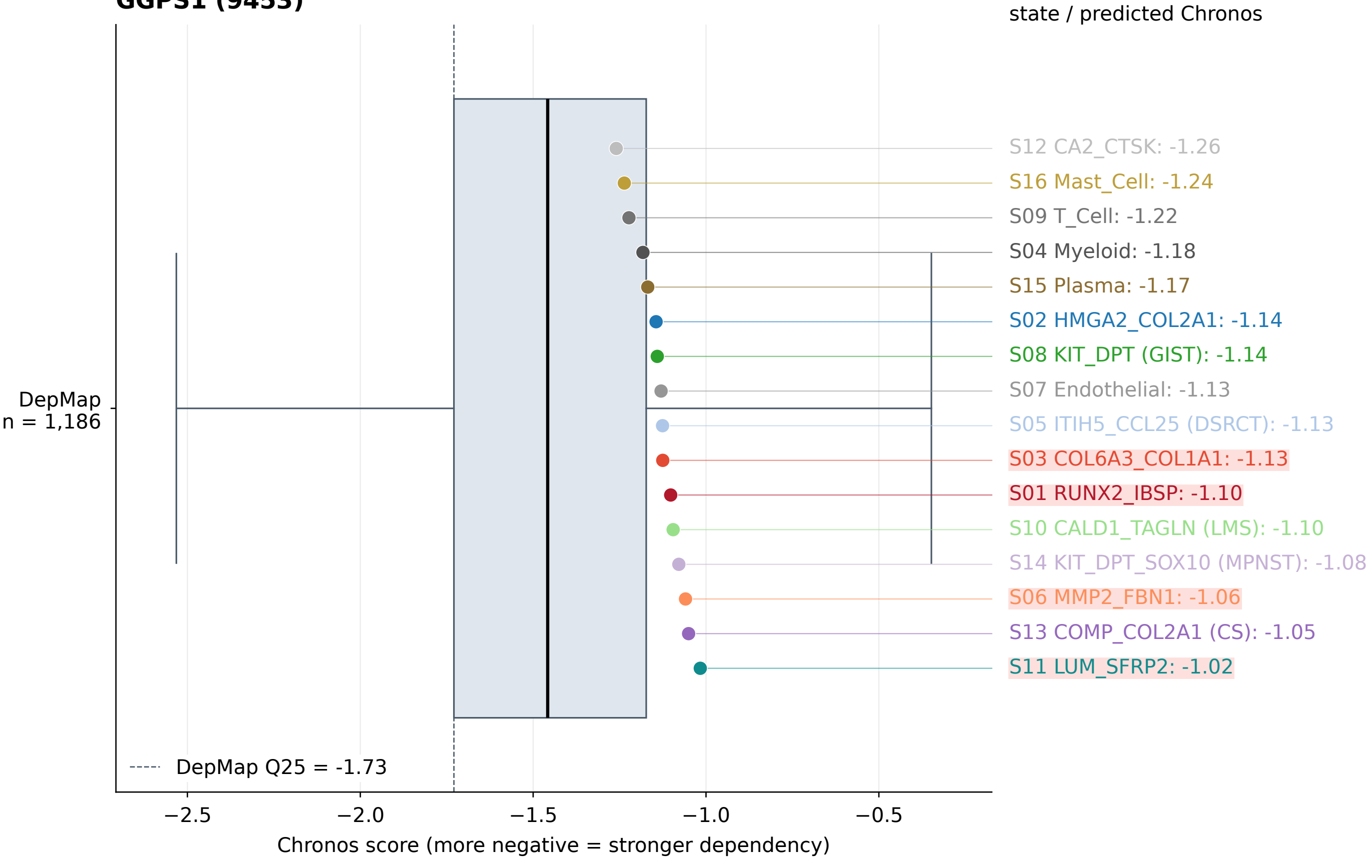

state / predicted Chronos
S12 CA2_CTSK: -1.26
S16 Mast_Cell: -1.24
S09 T_Cell: -1.22
S04 Myeloid: -1.18
S15 Plasma: -1.17
S02 HMGA2_COL2A1: -1.14
S08 KIT_DPT (GIST): -1.14
S07 Endothelial: -1.13
S05 ITIH5_CCL25 (DSRCT): -1.13
S03 COL6A3_COL1A1: -1.13
S01 RUNX2_IBSP: -1.10
S10 CALD1_TAGLN (LMS): -1.10
S14 KIT_DPT_SOX10 (MPNST): -1.08
S06 MMP2_FBN1: -1.06
S13 COMP_COL2A1 (CS): -1.05
S11 LUM_SFRP2: -1.02
DepMap
n = 1,186
DepMap Q25 = -1.73
−2.5
−2.0
−1.5
−1.0
−0.5
Chronos score (more negative = stronger dependency)

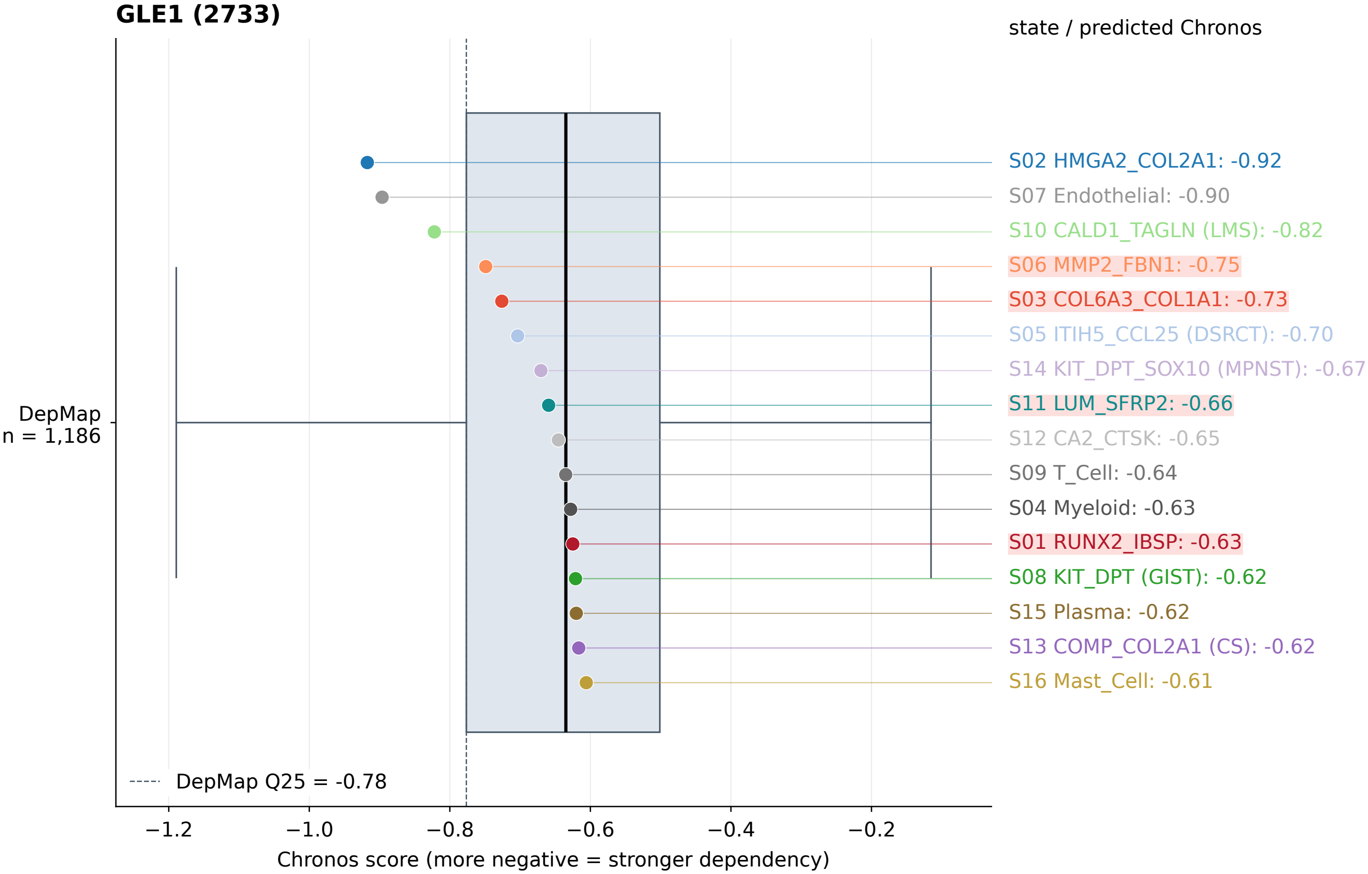

GLE1 (2733)
state / predicted Chronos
S02 HMGA2_COL2A1: -0.92
S07 Endothelial: -0.90
S10 CALD1_TAGLN (LMS): -0.82
S06 MMP2_FBN1: -0.75
S03 COL6A3_COL1A1: -0.73
S05 ITIH5_CCL25 (DSRCT): -0.70
S14 KIT_DPT_SOX10 (MPNST): -0.67
S11 LUM_SFRP2: -0.66
S12 CA2_CTSK: -0.65
S09 T_Cell: -0.64
S04 Myeloid: -0.63
S01 RUNX2_IBSP: -0.63
S08 KIT_DPT (GIST): -0.62
S15 Plasma: -0.62
S13 COMP_COL2A1 (CS): -0.62
S16 Mast_Cell: -0.61
DepMap
n = 1,186
DepMap Q25 = -0.78
−1.2
−1.0
−0.8
−0.6
−0.4
−0.2
Chronos score (more negative = stronger dependency)

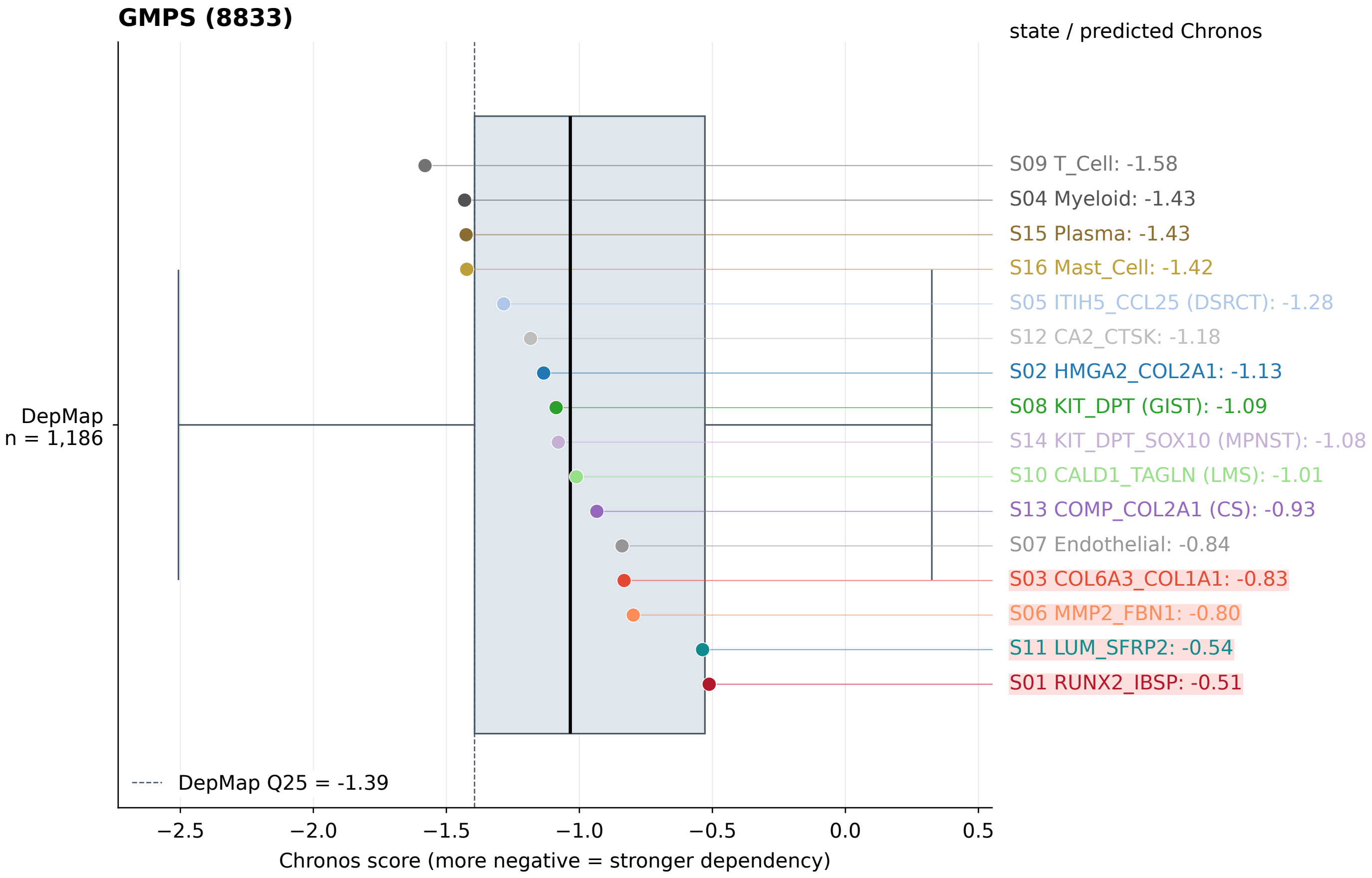

GMPS (8833)
state / predicted Chronos
S09 T_Cell: -1.58
S04 Myeloid: -1.43
S15 Plasma: -1.43
S16 Mast_Cell: -1.42
S05 ITIH5_CCL25 (DSRCT): -1.28
S12 CA2_CTSK: -1.18
S02 HMGA2_COL2A1: -1.13
S08 KIT_DPT (GIST): -1.09
S14 KIT_DPT_SOX10 (MPNST): -1.08
S10 CALD1_TAGLN (LMS): -1.01
S13 COMP_COL2A1 (CS): -0.93
S07 Endothelial: -0.84
S03 COL6A3_COL1A1: -0.83
S06 MMP2_FBN1: -0.80
S11 LUM_SFRP2: -0.54
S01 RUNX2_IBSP: -0.51
DepMap
n = 1,186
DepMap Q25 = -1.39
−2.5
−2.0
−1.5
−1.0
−0.5
0.0
0.5
Chronos score (more negative = stronger dependency)

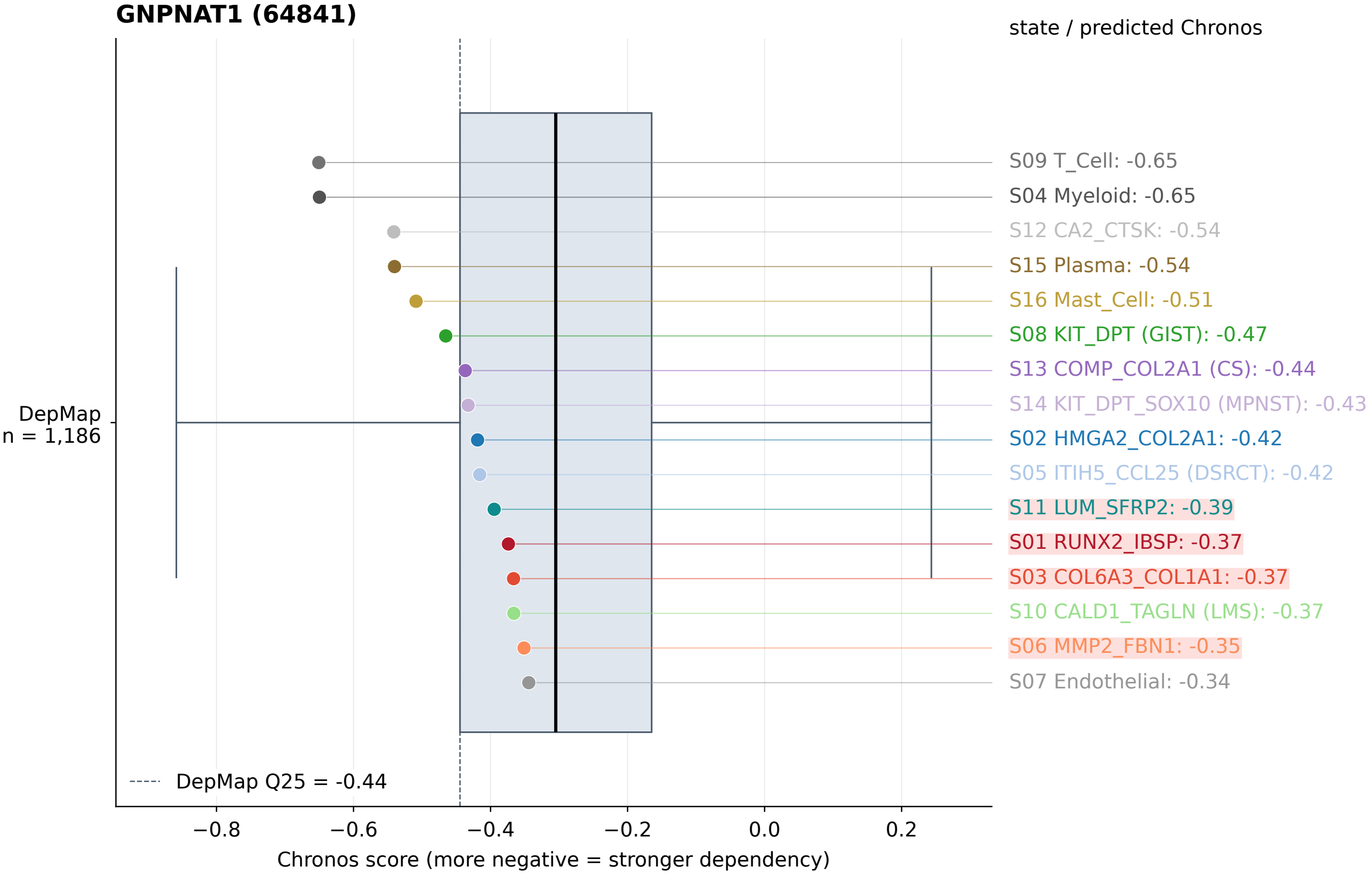

GNPNAT1 (64841)
state / predicted Chronos
S09 T_Cell: -0.65
S04 Myeloid: -0.65
S12 CA2_CTSK: -0.54
S15 Plasma: -0.54
S16 Mast_Cell: -0.51
S08 KIT_DPT (GIST): -0.47
S13 COMP_COL2A1 (CS): -0.44
S14 KIT_DPT_SOX10 (MPNST): -0.43
S02 HMGA2_COL2A1: -0.42
S05 ITIH5_CCL25 (DSRCT): -0.42
S11 LUM_SFRP2: -0.39
S01 RUNX2_IBSP: -0.37
S03 COL6A3_COL1A1: -0.37
S10 CALD1_TAGLN (LMS): -0.37
S06 MMP2_FBN1: -0.35
S07 Endothelial: -0.34
DepMap
n = 1,186
DepMap Q25 = -0.44
−0.8
−0.6
−0.4
−0.2
0.0
0.2
Chronos score (more negative = stronger dependency)

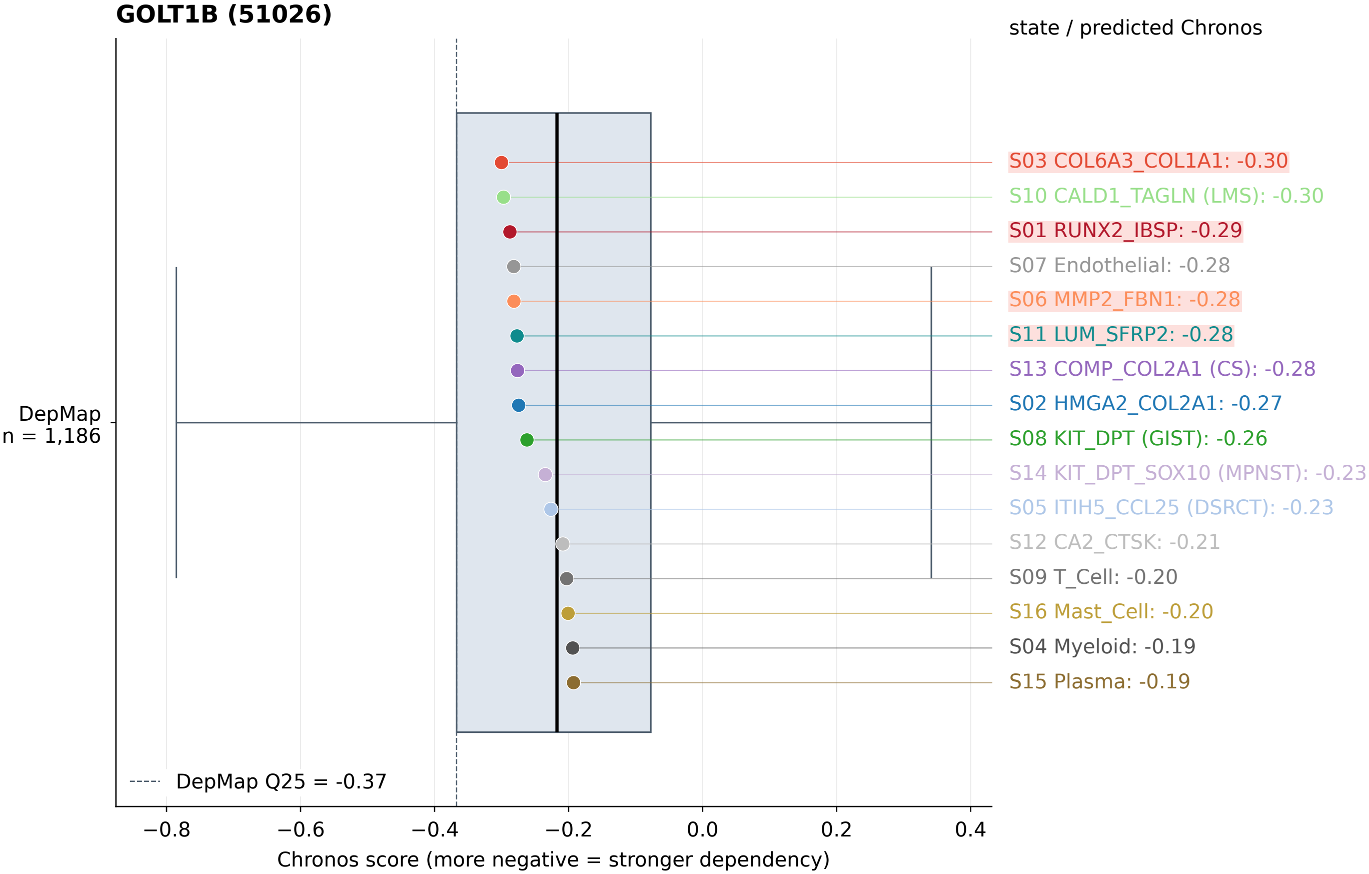

GOLT1B (51026)
state / predicted Chronos
S03 COL6A3_COL1A1: -0.30
S10 CALD1_TAGLN (LMS): -0.30
S01 RUNX2_IBSP: -0.29
S07 Endothelial: -0.28
S06 MMP2_FBN1: -0.28
S11 LUM_SFRP2: -0.28
S13 COMP_COL2A1 (CS): -0.28
S02 HMGA2_COL2A1: -0.27
S08 KIT_DPT (GIST): -0.26
S14 KIT_DPT_SOX10 (MPNST): -0.23
S05 ITIH5_CCL25 (DSRCT): -0.23
S12 CA2_CTSK: -0.21
S09 T_Cell: -0.20
S16 Mast_Cell: -0.20
S04 Myeloid: -0.19
S15 Plasma: -0.19
DepMap
n = 1,186
DepMap Q25 = -0.37
−0.8 −0.6 −0.4 −0.2 0.0 0.2 0.4
Chronos score (more negative = stronger dependency)

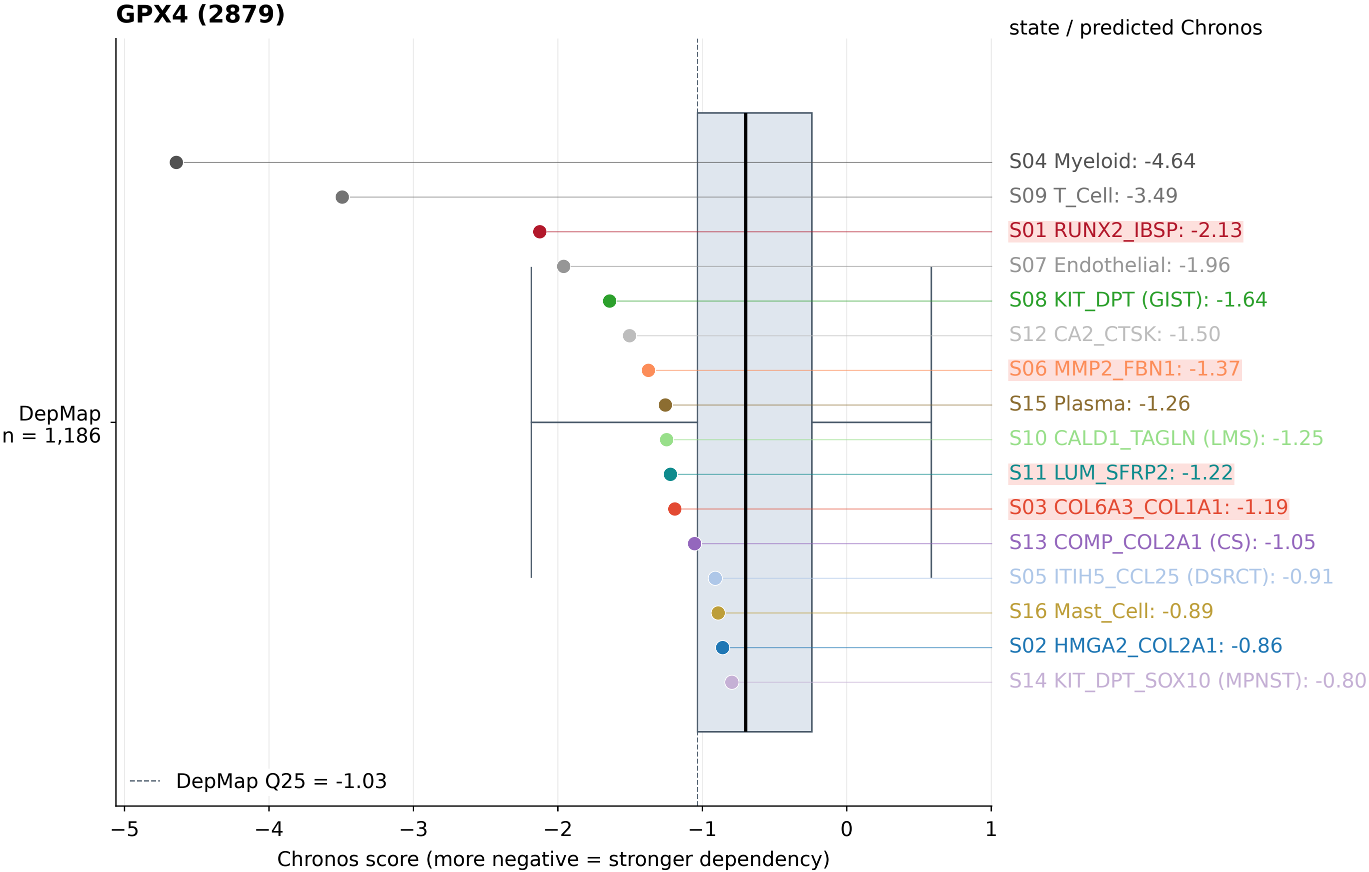

GPX4 (2879)
state / predicted Chronos
S04 Myeloid: -4.64
S09 T_Cell: -3.49
S01 RUNX2_IBSP: -2.13
S07 Endothelial: -1.96
S08 KIT_DPT (GIST): -1.64
S12 CA2_CTSK: -1.50
S06 MMP2_FBN1: -1.37
S15 Plasma: -1.26
S10 CALD1_TAGLN (LMS): -1.25
S11 LUM_SFRP2: -1.22
S03 COL6A3_COL1A1: -1.19
S13 COMP_COL2A1 (CS): -1.05
S05 ITIH5_CCL25 (DSRCT): -0.91
S16 Mast_Cell: -0.89
S02 HMGA2_COL2A1: -0.86
S14 KIT_DPT_SOX10 (MPNST): -0.80
DepMap
n = 1,186
DepMap Q25 = -1.03
−5 −4 −3 −2 −1 0 1
Chronos score (more negative = stronger dependency)

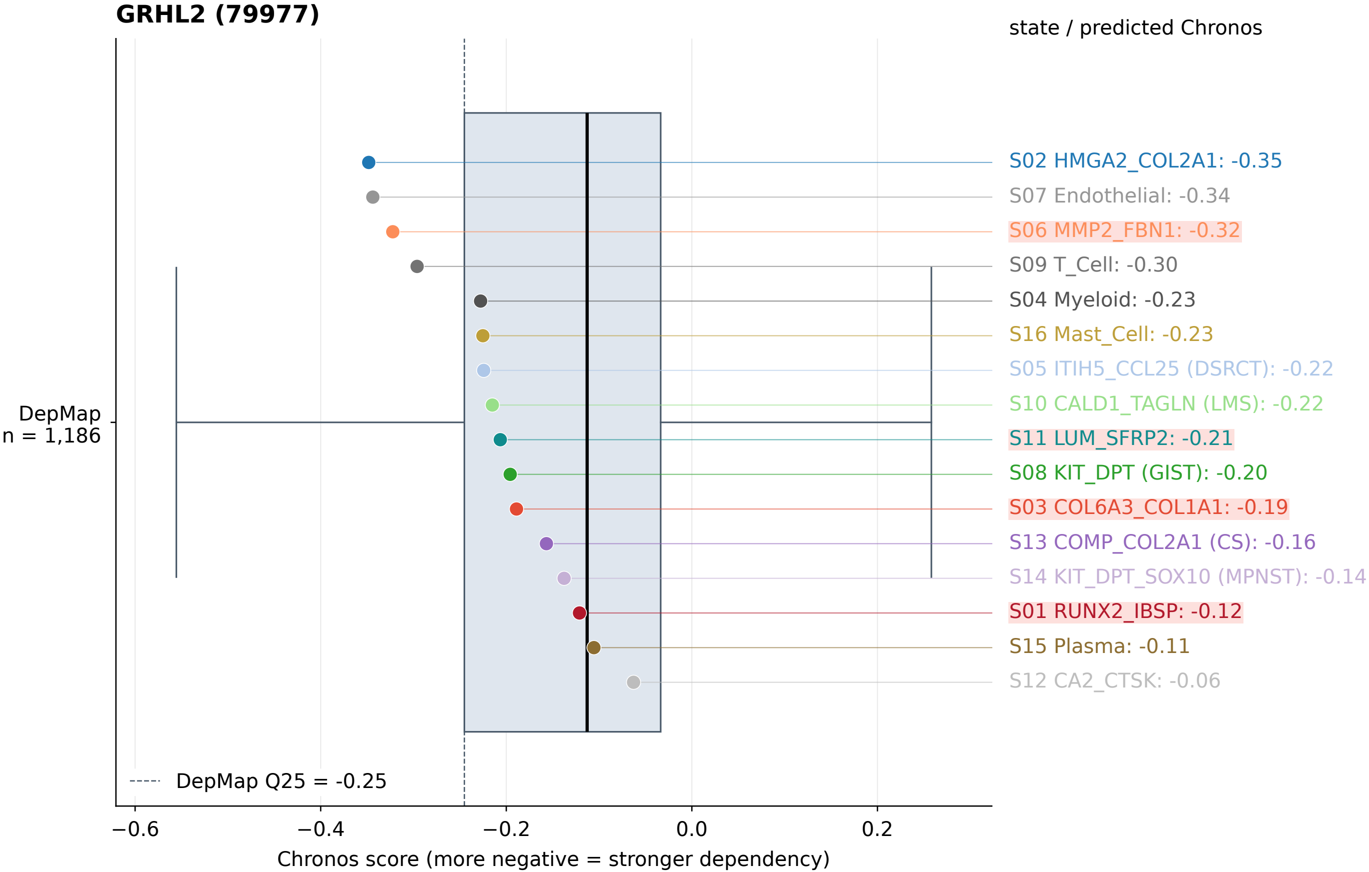

GRHL2 (79977)
state / predicted Chronos
S02 HMGA2_COL2A1: -0.35
S07 Endothelial: -0.34
S06 MMP2_FBN1: -0.32
S09 T_Cell: -0.30
S04 Myeloid: -0.23
S16 Mast_Cell: -0.23
S05 ITIH5_CCL25 (DSRCT): -0.22
S10 CALD1_TAGLN (LMS): -0.22
S11 LUM_SFRP2: -0.21
S08 KIT_DPT (GIST): -0.20
S03 COL6A3_COL1A1: -0.19
S13 COMP_COL2A1 (CS): -0.16
S14 KIT_DPT_SOX10 (MPNST): -0.14
S01 RUNX2_IBSP: -0.12
S15 Plasma: -0.11
S12 CA2_CTSK: -0.06
DepMap
n = 1,186
DepMap Q25 = -0.25
−0.6
−0.4
−0.2
0.0
0.2
Chronos score (more negative = stronger dependency)

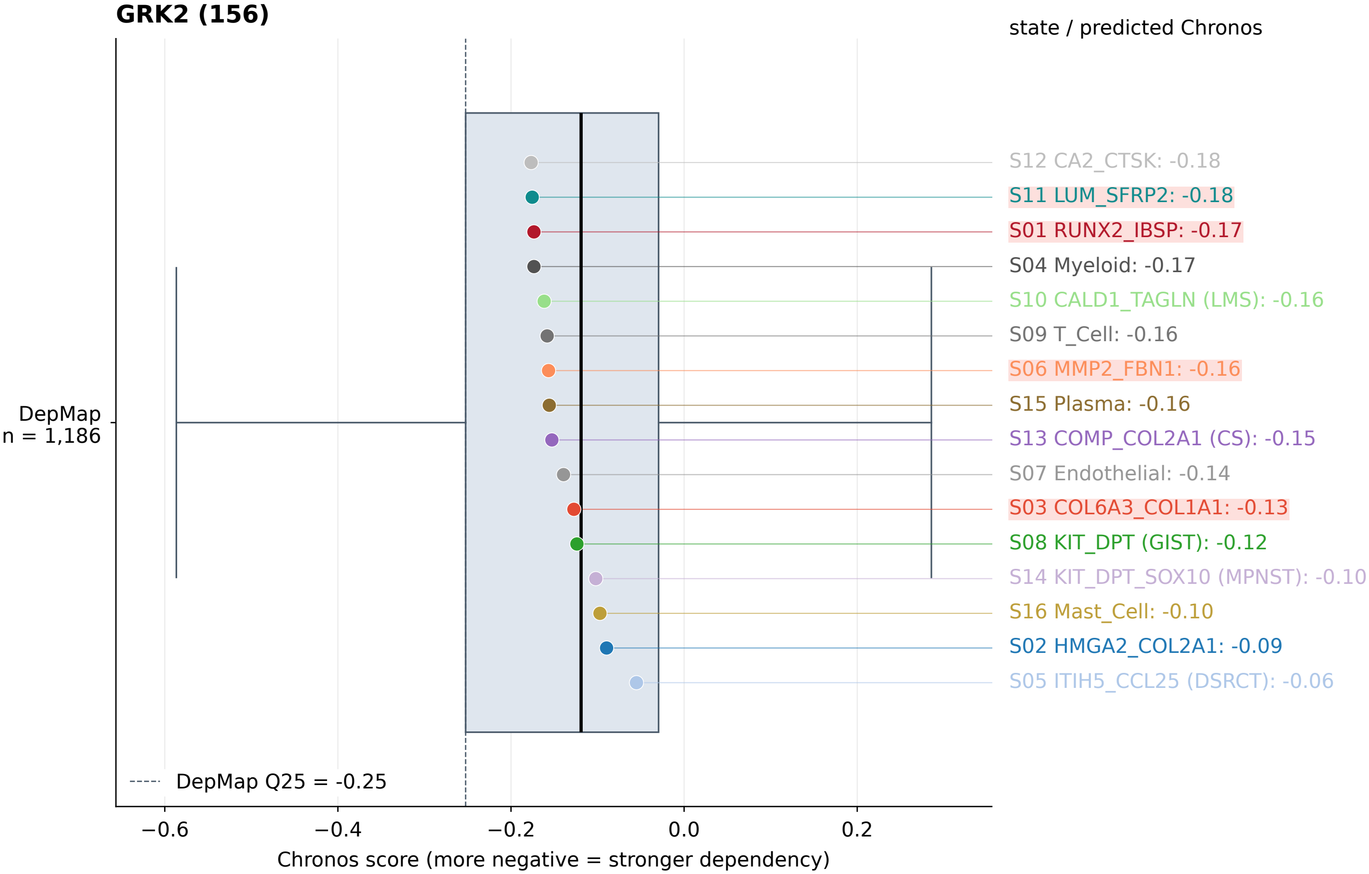

GRK2 (156)
state / predicted Chronos
S12 CA2_CTSK: -0.18
S11 LUM_SFRP2: -0.18
S01 RUNX2_IBSP: -0.17
S04 Myeloid: -0.17
S10 CALD1_TAGLN (LMS): -0.16
S09 T_Cell: -0.16
S06 MMP2_FBN1: -0.16
S15 Plasma: -0.16
S13 COMP_COL2A1 (CS): -0.15
S07 Endothelial: -0.14
S03 COL6A3_COL1A1: -0.13
S08 KIT_DPT (GIST): -0.12
S14 KIT_DPT_SOX10 (MPNST): -0.10
S16 Mast_Cell: -0.10
S02 HMGA2_COL2A1: -0.09
S05 ITIH5_CCL25 (DSRCT): -0.06
DepMap
n = 1,186
DepMap Q25 = -0.25
−0.6
−0.4
−0.2
0.0
0.2
Chronos score (more negative = stronger dependency)

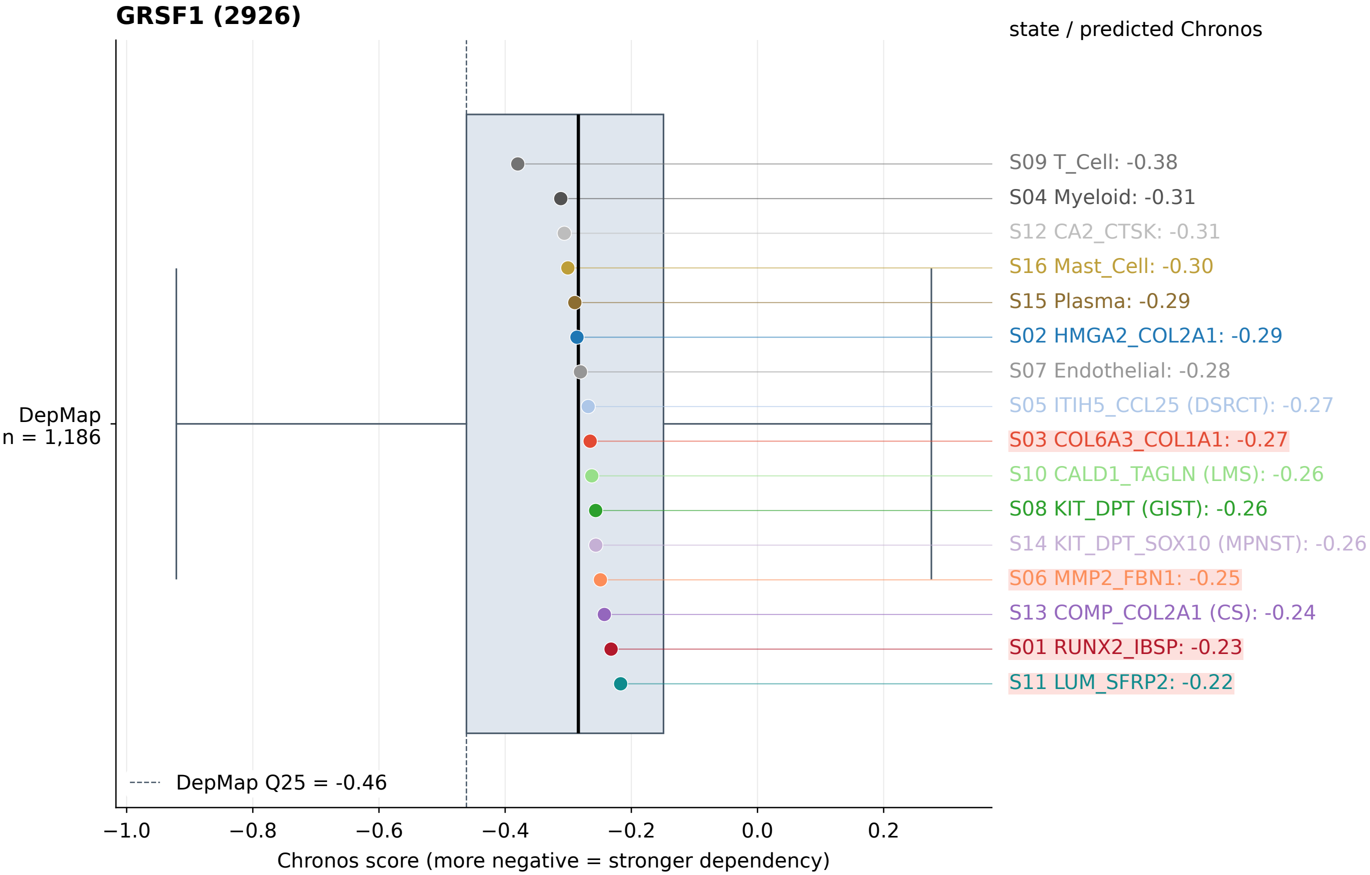

GRSF1 (2926)
state / predicted Chronos
S09 T_Cell: -0.38
S04 Myeloid: -0.31
S12 CA2_CTSK: -0.31
S16 Mast_Cell: -0.30
S15 Plasma: -0.29
S02 HMGA2_COL2A1: -0.29
S07 Endothelial: -0.28
S05 ITIH5_CCL25 (DSRCT): -0.27
S03 COL6A3_COL1A1: -0.27
S10 CALD1_TAGLN (LMS): -0.26
S08 KIT_DPT (GIST): -0.26
S14 KIT_DPT_SOX10 (MPNST): -0.26
S06 MMP2_FBN1: -0.25
S13 COMP_COL2A1 (CS): -0.24
S01 RUNX2_IBSP: -0.23
S11 LUM_SFRP2: -0.22
DepMap
n = 1,186
DepMap Q25 = -0.46
−1.0 −0.8 −0.6 −0.4 −0.2 0.0 0.2
Chronos score (more negative = stronger dependency)

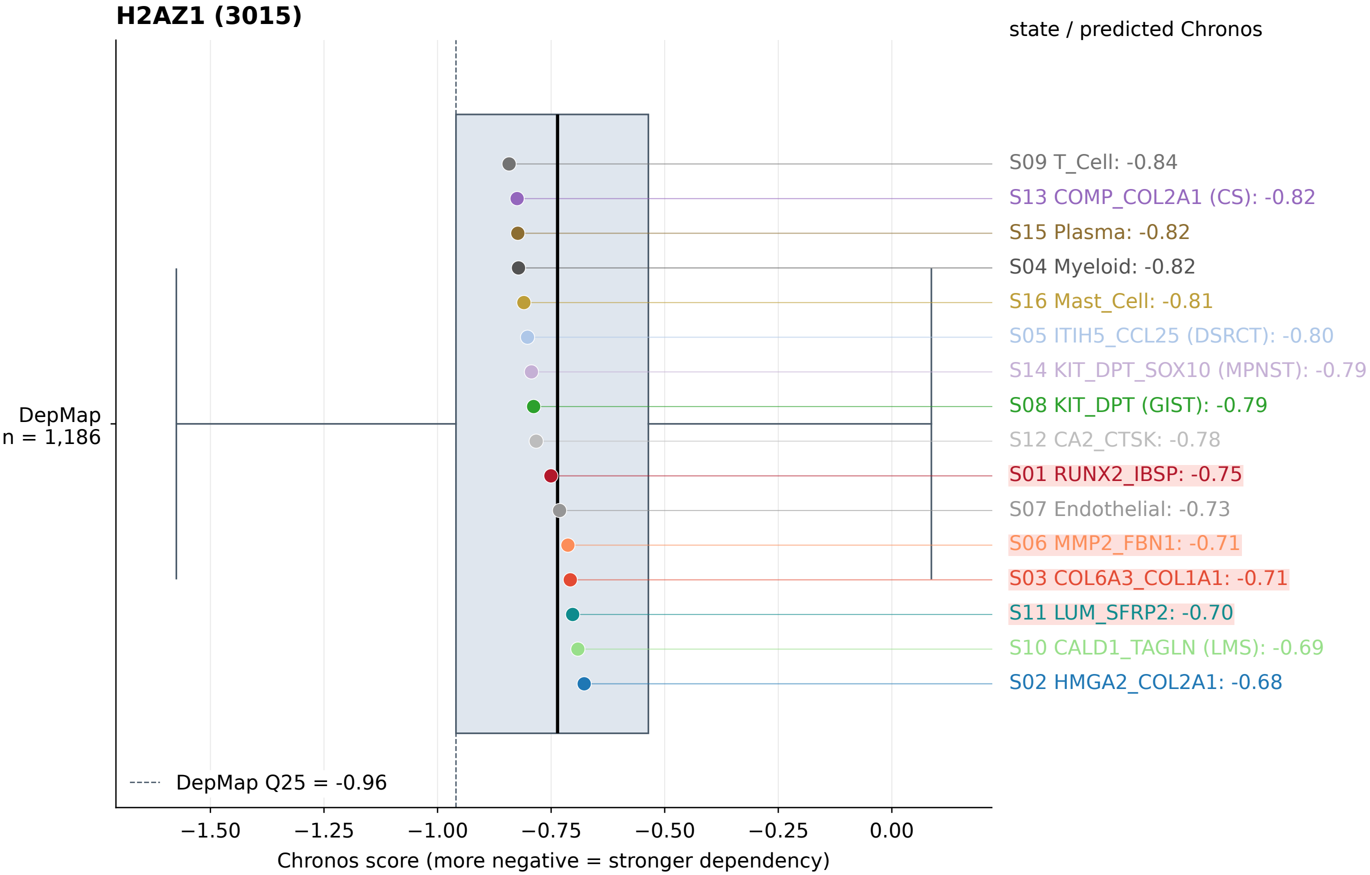

H2AZ1 (3015)
state / predicted Chronos
S09 T_Cell: -0.84
S13 COMP_COL2A1 (CS): -0.82
S15 Plasma: -0.82
S04 Myeloid: -0.82
S16 Mast_Cell: -0.81
S05 ITIH5_CCL25 (DSRCT): -0.80
S14 KIT_DPT_SOX10 (MPNST): -0.79
S08 KIT_DPT (GIST): -0.79
S12 CA2_CTSK: -0.78
S01 RUNX2_IBSP: -0.75
S07 Endothelial: -0.73
S06 MMP2_FBN1: -0.71
S03 COL6A3_COL1A1: -0.71
S11 LUM_SFRP2: -0.70
S10 CALD1_TAGLN (LMS): -0.69
S02 HMGA2_COL2A1: -0.68
DepMap
n = 1,186
DepMap Q25 = -0.96
−1.50
−1.25
−1.00
−0.75
−0.50
−0.25
0.00
Chronos score (more negative = stronger dependency)

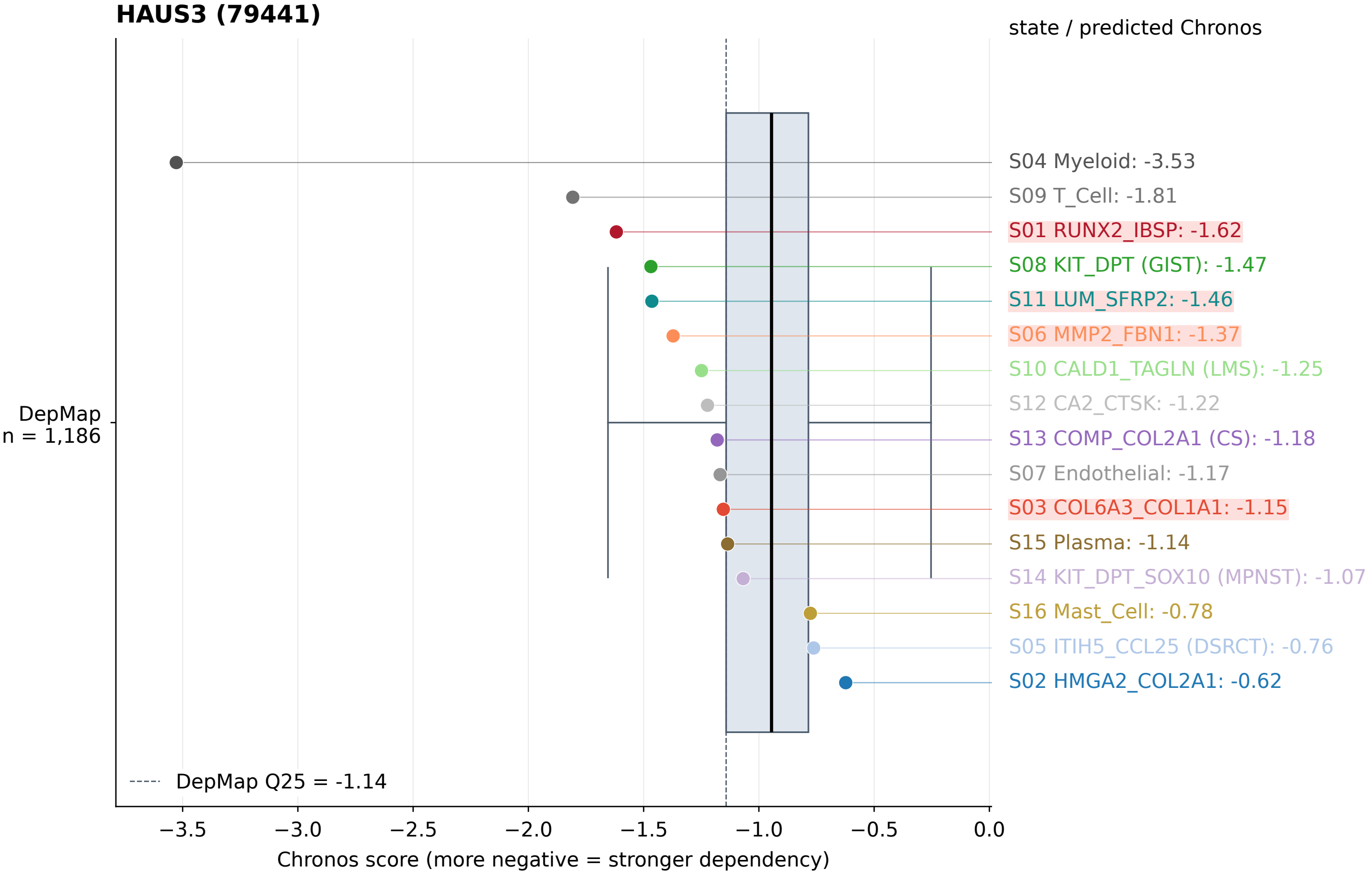

HAUS3 (79441)
state / predicted Chronos
S04 Myeloid: -3.53
S09 T_Cell: -1.81
S01 RUNX2_IBSP: -1.62
S08 KIT_DPT (GIST): -1.47
S11 LUM_SFRP2: -1.46
S06 MMP2_FBN1: -1.37
S10 CALD1_TAGLN (LMS): -1.25
S12 CA2_CTSK: -1.22
S13 COMP_COL2A1 (CS): -1.18
S07 Endothelial: -1.17
S03 COL6A3_COL1A1: -1.15
S15 Plasma: -1.14
S14 KIT_DPT_SOX10 (MPNST): -1.07
S16 Mast_Cell: -0.78
S05 ITIH5_CCL25 (DSRCT): -0.76
S02 HMGA2_COL2A1: -0.62
DepMap
n = 1,186
DepMap Q25 = -1.14
−3.5 −3.0 −2.5 −2.0 −1.5 −1.0 −0.5 0.0
Chronos score (more negative = stronger dependency)

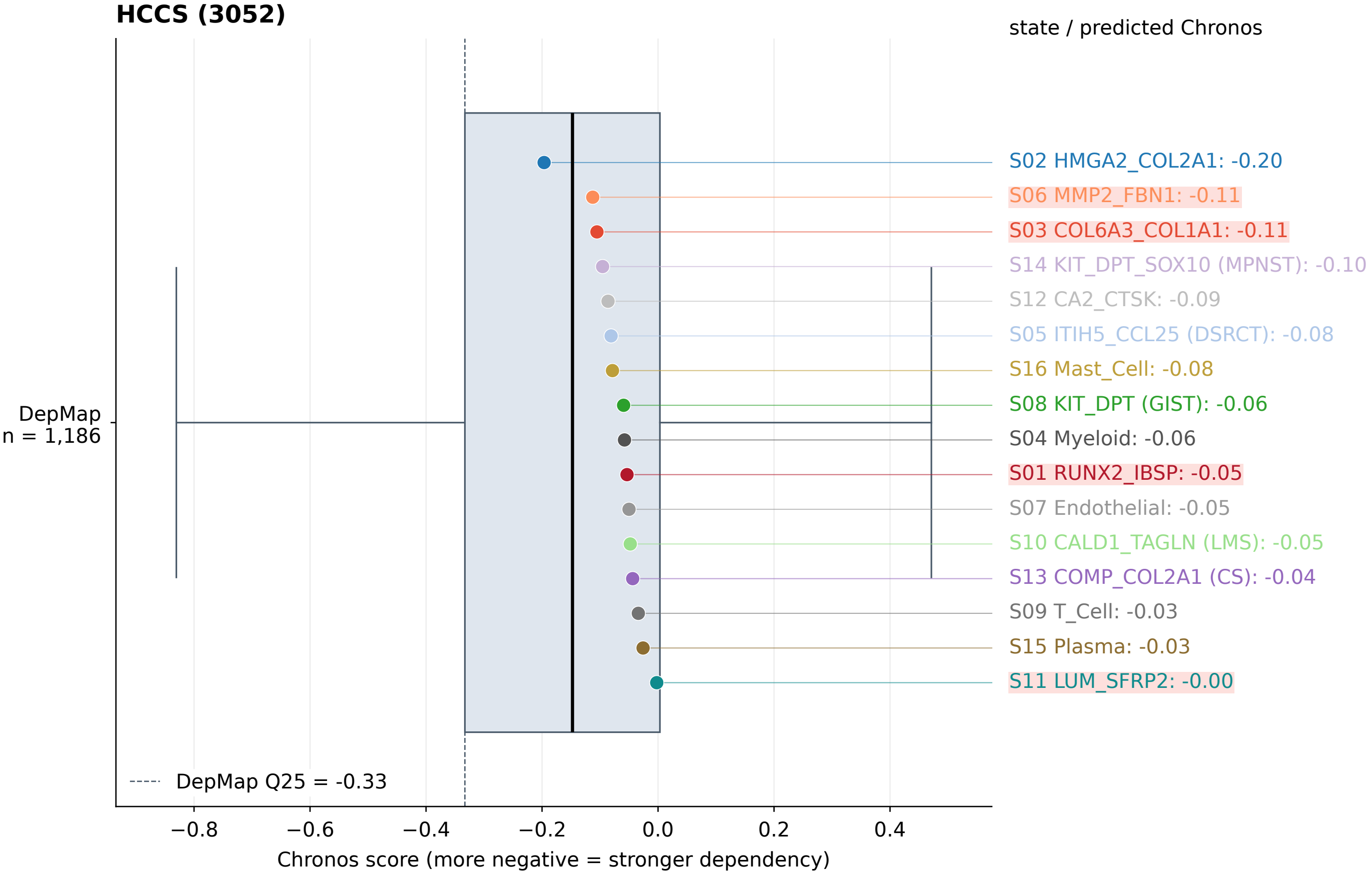

HCCS (3052)
state / predicted Chronos
S02 HMGA2_COL2A1: -0.20
S06 MMP2_FBN1: -0.11
S03 COL6A3_COL1A1: -0.11
S14 KIT_DPT_SOX10 (MPNST): -0.10
S12 CA2_CTSK: -0.09
S05 ITIH5_CCL25 (DSRCT): -0.08
S16 Mast_Cell: -0.08
S08 KIT_DPT (GIST): -0.06
S04 Myeloid: -0.06
S01 RUNX2_IBSP: -0.05
S07 Endothelial: -0.05
S10 CALD1_TAGLN (LMS): -0.05
S13 COMP_COL2A1 (CS): -0.04
S09 T_Cell: -0.03
S15 Plasma: -0.03
S11 LUM_SFRP2: -0.00
DepMap
n = 1,186
DepMap Q25 = -0.33
−0.8 −0.6 −0.4 −0.2 0.0 0.2 0.4
Chronos score (more negative = stronger dependency)

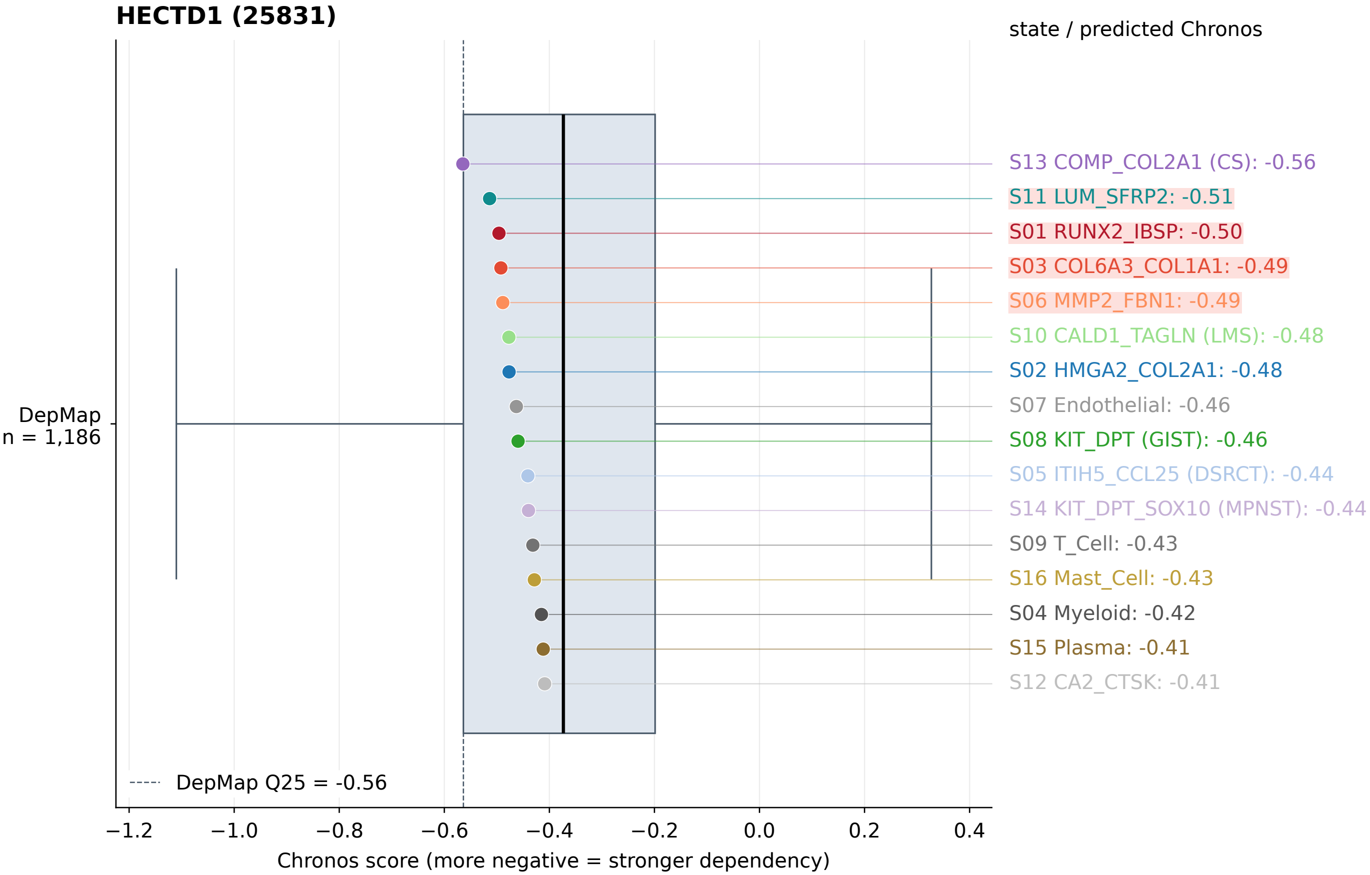

HECTD1 (25831)
state / predicted Chronos
S13 COMP_COL2A1 (CS): -0.56
S11 LUM_SFRP2: -0.51
S01 RUNX2_IBSP: -0.50
S03 COL6A3_COL1A1: -0.49
S06 MMP2_FBN1: -0.49
S10 CALD1_TAGLN (LMS): -0.48
S02 HMGA2_COL2A1: -0.48
S07 Endothelial: -0.46
S08 KIT_DPT (GIST): -0.46
S05 ITIH5_CCL25 (DSRCT): -0.44
S14 KIT_DPT_SOX10 (MPNST): -0.44
S09 T_Cell: -0.43
S16 Mast_Cell: -0.43
S04 Myeloid: -0.42
S15 Plasma: -0.41
S12 CA2_CTSK: -0.41
DepMap
n = 1,186
DepMap Q25 = -0.56
−1.2 −1.0 −0.8 −0.6 −0.4 −0.2 0.0 0.2 0.4
Chronos score (more negative = stronger dependency)

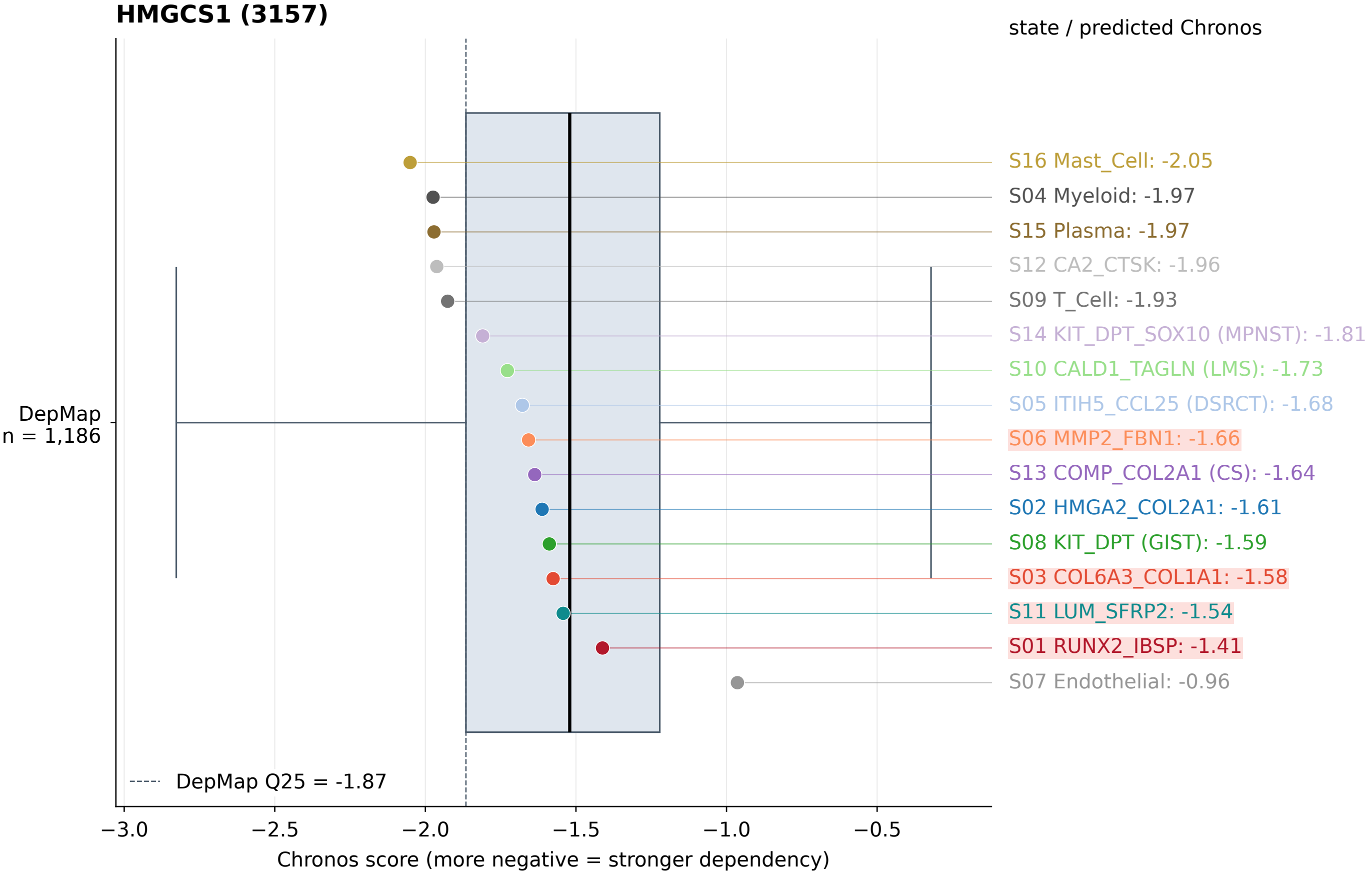

HMGCS1 (3157)
state / predicted Chronos
S16 Mast_Cell: -2.05
S04 Myeloid: -1.97
S15 Plasma: -1.97
S12 CA2_CTSK: -1.96
S09 T_Cell: -1.93
S14 KIT_DPT_SOX10 (MPNST): -1.81
S10 CALD1_TAGLN (LMS): -1.73
S05 ITIH5_CCL25 (DSRCT): -1.68
S06 MMP2_FBN1: -1.66
S13 COMP_COL2A1 (CS): -1.64
S02 HMGA2_COL2A1: -1.61
S08 KIT_DPT (GIST): -1.59
S03 COL6A3_COL1A1: -1.58
S11 LUM_SFRP2: -1.54
S01 RUNX2_IBSP: -1.41
S07 Endothelial: -0.96
DepMap
n = 1,186
DepMap Q25 = -1.87
−3.0
−2.5
−2.0
−1.5
−1.0
−0.5
Chronos score (more negative = stronger dependency)

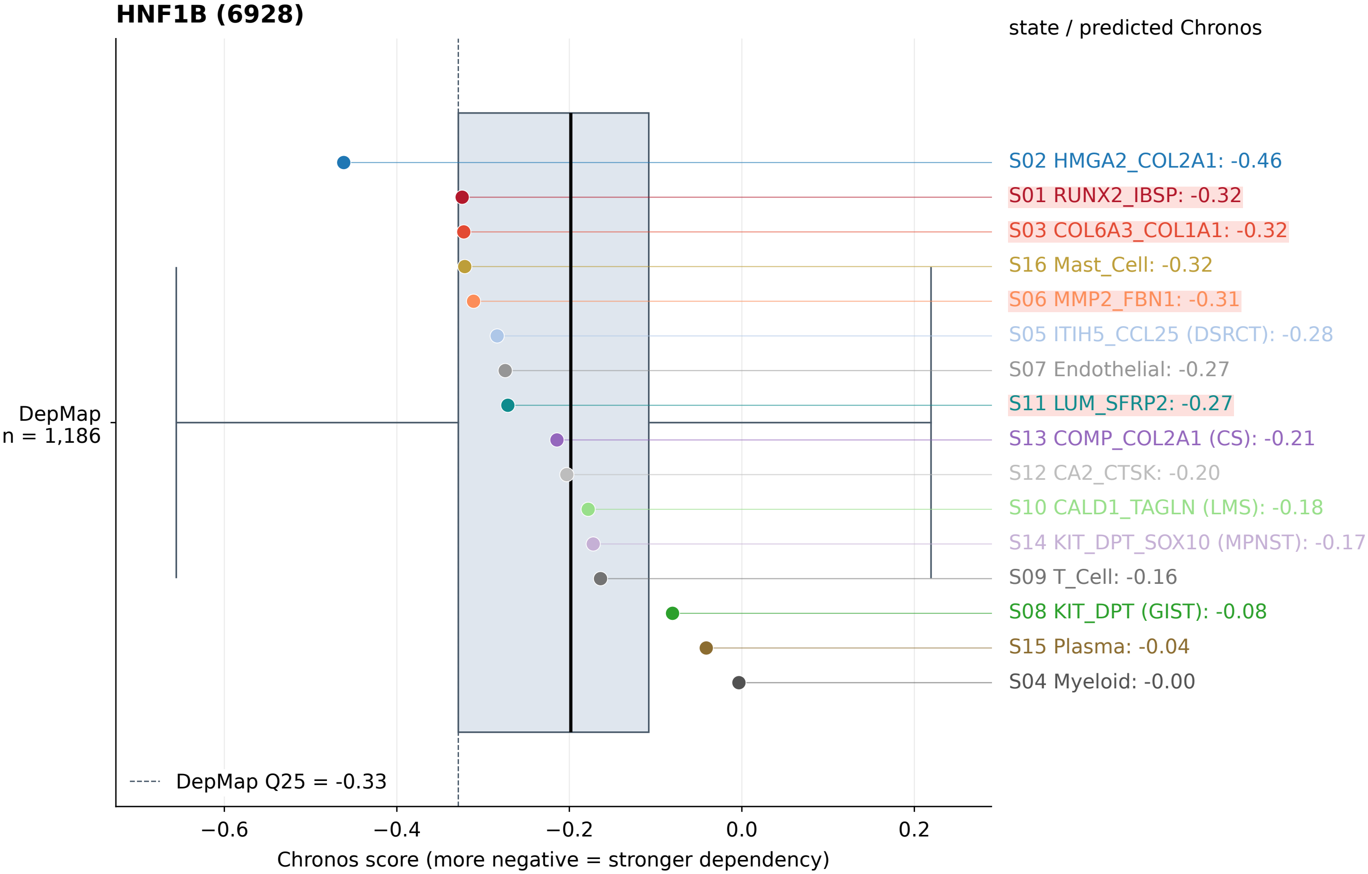

HNF1B (6928)
state / predicted Chronos
S02 HMGA2_COL2A1: -0.46
S01 RUNX2_IBSP: -0.32
S03 COL6A3_COL1A1: -0.32
S16 Mast_Cell: -0.32
S06 MMP2_FBN1: -0.31
S05 ITIH5_CCL25 (DSRCT): -0.28
S07 Endothelial: -0.27
S11 LUM_SFRP2: -0.27
S13 COMP_COL2A1 (CS): -0.21
S12 CA2_CTSK: -0.20
S10 CALD1_TAGLN (LMS): -0.18
S14 KIT_DPT_SOX10 (MPNST): -0.17
S09 T_Cell: -0.16
S08 KIT_DPT (GIST): -0.08
S15 Plasma: -0.04
S04 Myeloid: -0.00
DepMap
n = 1,186
DepMap Q25 = -0.33
−0.6
−0.4
−0.2
0.0
0.2
Chronos score (more negative = stronger dependency)

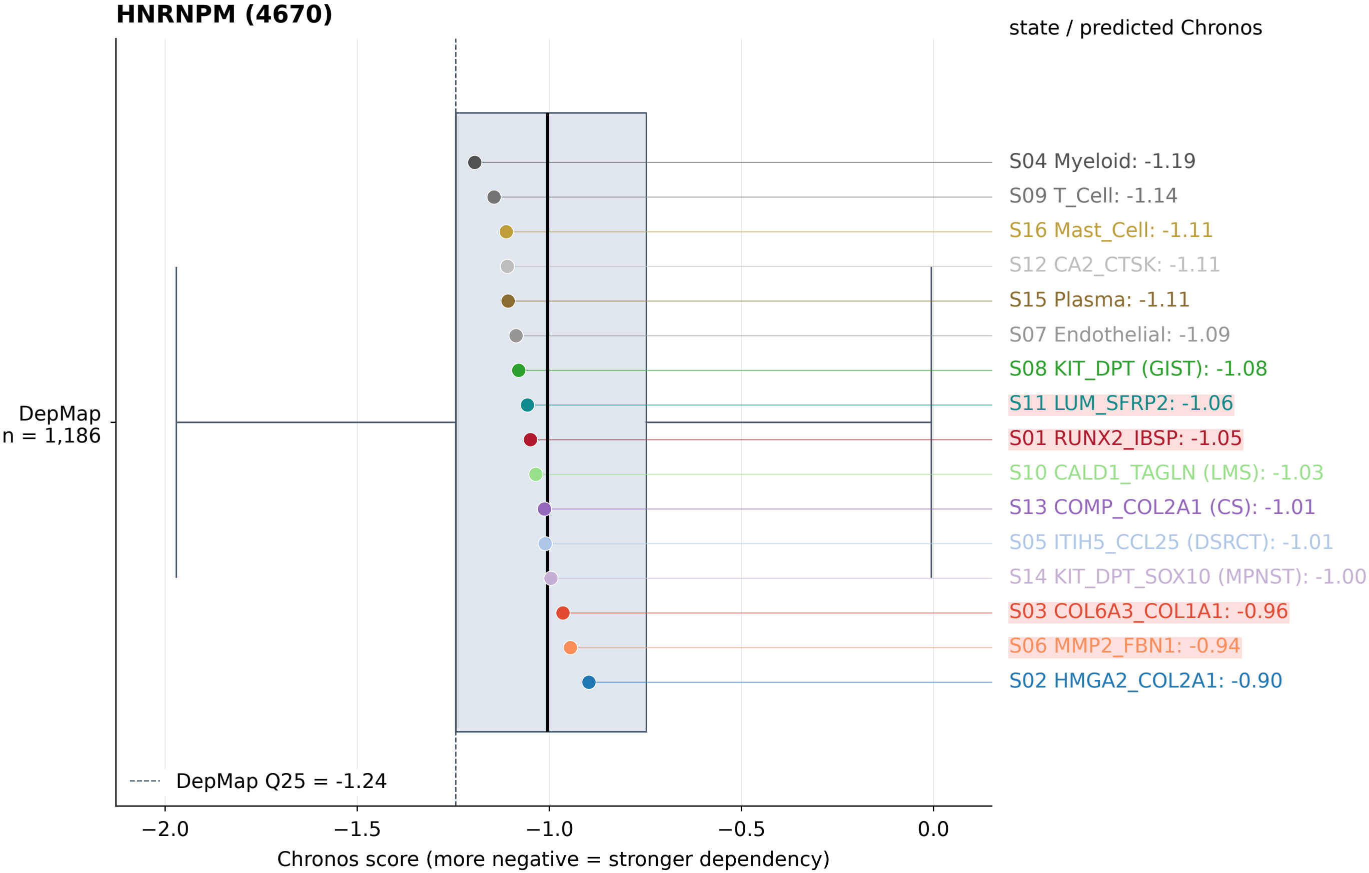

HNRNPM (4670)
state / predicted Chronos
S04 Myeloid: -1.19
S09 T_Cell: -1.14
S16 Mast_Cell: -1.11
S12 CA2_CTSK: -1.11
S15 Plasma: -1.11
S07 Endothelial: -1.09
S08 KIT_DPT (GIST): -1.08
S11 LUM_SFRP2: -1.06
S01 RUNX2_IBSP: -1.05
S10 CALD1_TAGLN (LMS): -1.03
S13 COMP_COL2A1 (CS): -1.01
S05 ITIH5_CCL25 (DSRCT): -1.01
S14 KIT_DPT_SOX10 (MPNST): -1.00
S03 COL6A3_COL1A1: -0.96
S06 MMP2_FBN1: -0.94
S02 HMGA2_COL2A1: -0.90
DepMap
n = 1,186
DepMap Q25 = -1.24
−2.0
−1.5
−1.0
−0.5
0.0
Chronos score (more negative = stronger dependency)

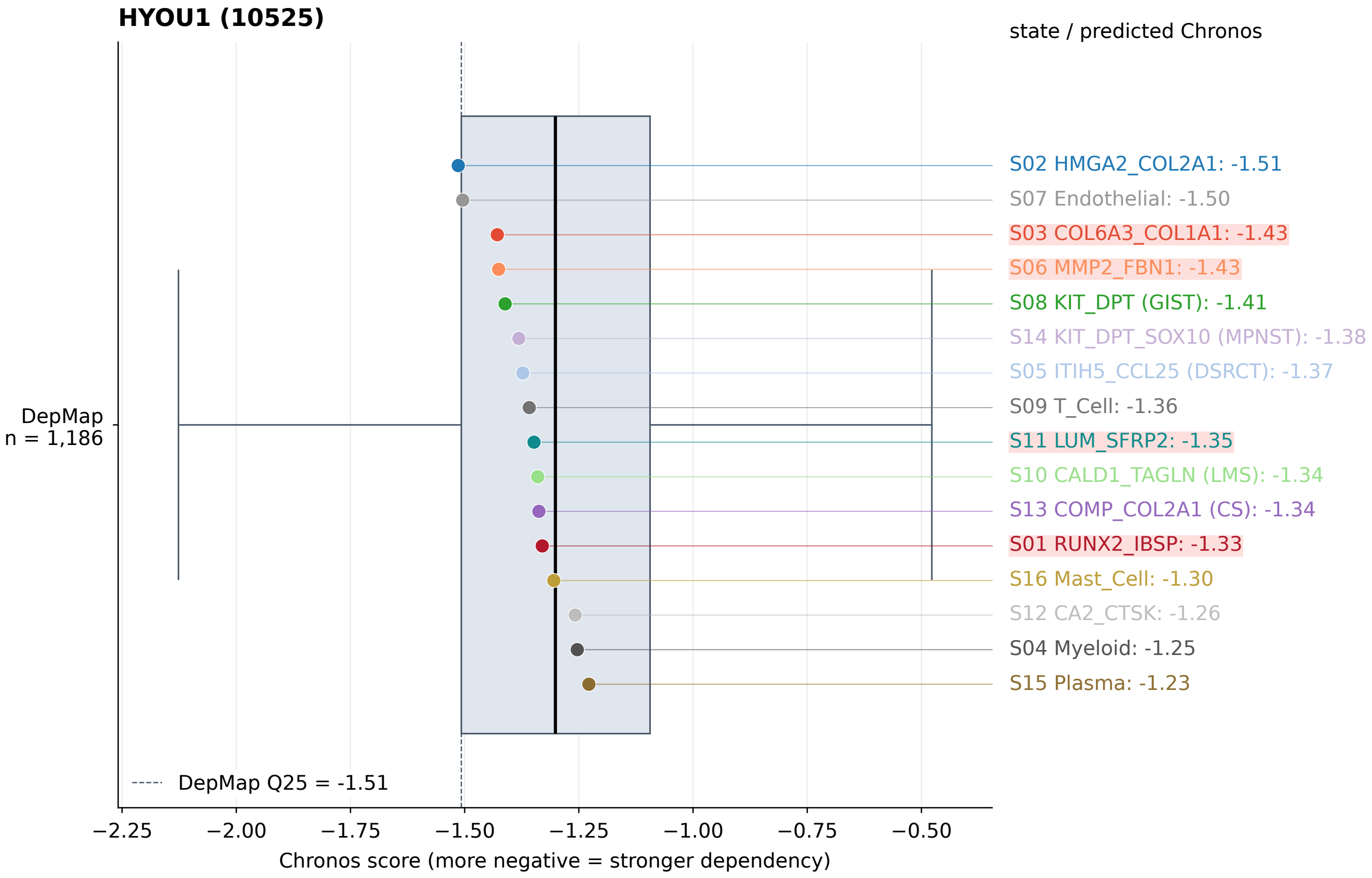

HYOU1 (10525)
state / predicted Chronos
S02 HMGA2_COL2A1: -1.51
S07 Endothelial: -1.50
S03 COL6A3_COL1A1: -1.43
S06 MMP2_FBN1: -1.43
S08 KIT_DPT (GIST): -1.41
S14 KIT_DPT_SOX10 (MPNST): -1.38
S05 ITIH5_CCL25 (DSRCT): -1.37
S09 T_Cell: -1.36
S11 LUM_SFRP2: -1.35
S10 CALD1_TAGLN (LMS): -1.34
S13 COMP_COL2A1 (CS): -1.34
S01 RUNX2_IBSP: -1.33
S16 Mast_Cell: -1.30
S12 CA2_CTSK: -1.26
S04 Myeloid: -1.25
S15 Plasma: -1.23
DepMap
n = 1,186
DepMap Q25 = -1.51
−2.25 −2.00 −1.75 −1.50 −1.25 −1.00 −0.75 −0.50
Chronos score (more negative = stronger dependency)

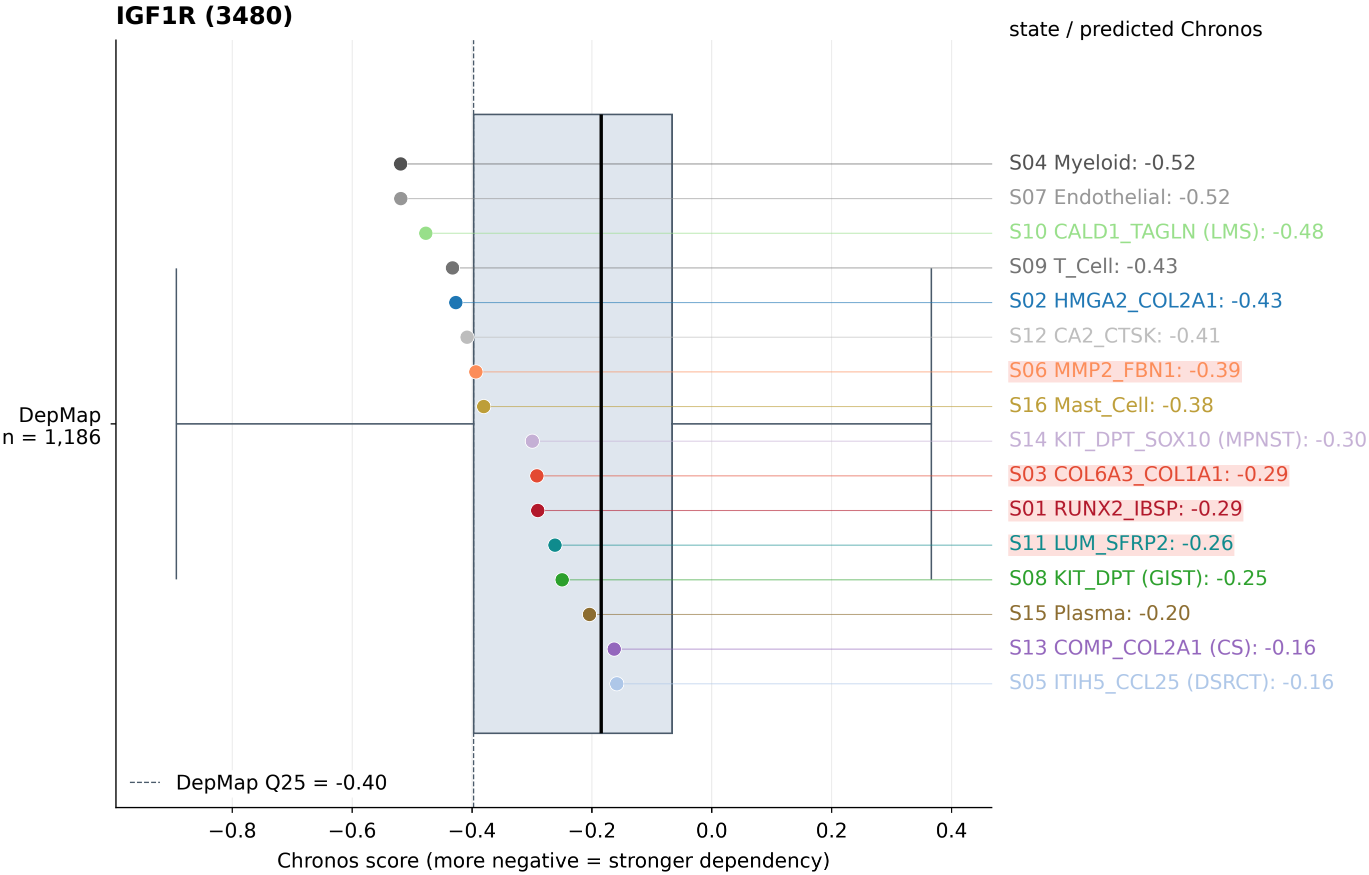

IGF1R (3480)
state / predicted Chronos
S04 Myeloid: -0.52
S07 Endothelial: -0.52
S10 CALD1_TAGLN (LMS): -0.48
S09 T_Cell: -0.43
S02 HMGA2_COL2A1: -0.43
S12 CA2_CTSK: -0.41
S06 MMP2_FBN1: -0.39
S16 Mast_Cell: -0.38
S14 KIT_DPT_SOX10 (MPNST): -0.30
S03 COL6A3_COL1A1: -0.29
S01 RUNX2_IBSP: -0.29
S11 LUM_SFRP2: -0.26
S08 KIT_DPT (GIST): -0.25
S15 Plasma: -0.20
S13 COMP_COL2A1 (CS): -0.16
S05 ITIH5_CCL25 (DSRCT): -0.16
DepMap
n = 1,186
DepMap Q25 = -0.40
−0.8
−0.6
−0.4
−0.2
0.0
0.2
0.4
Chronos score (more negative = stronger dependency)

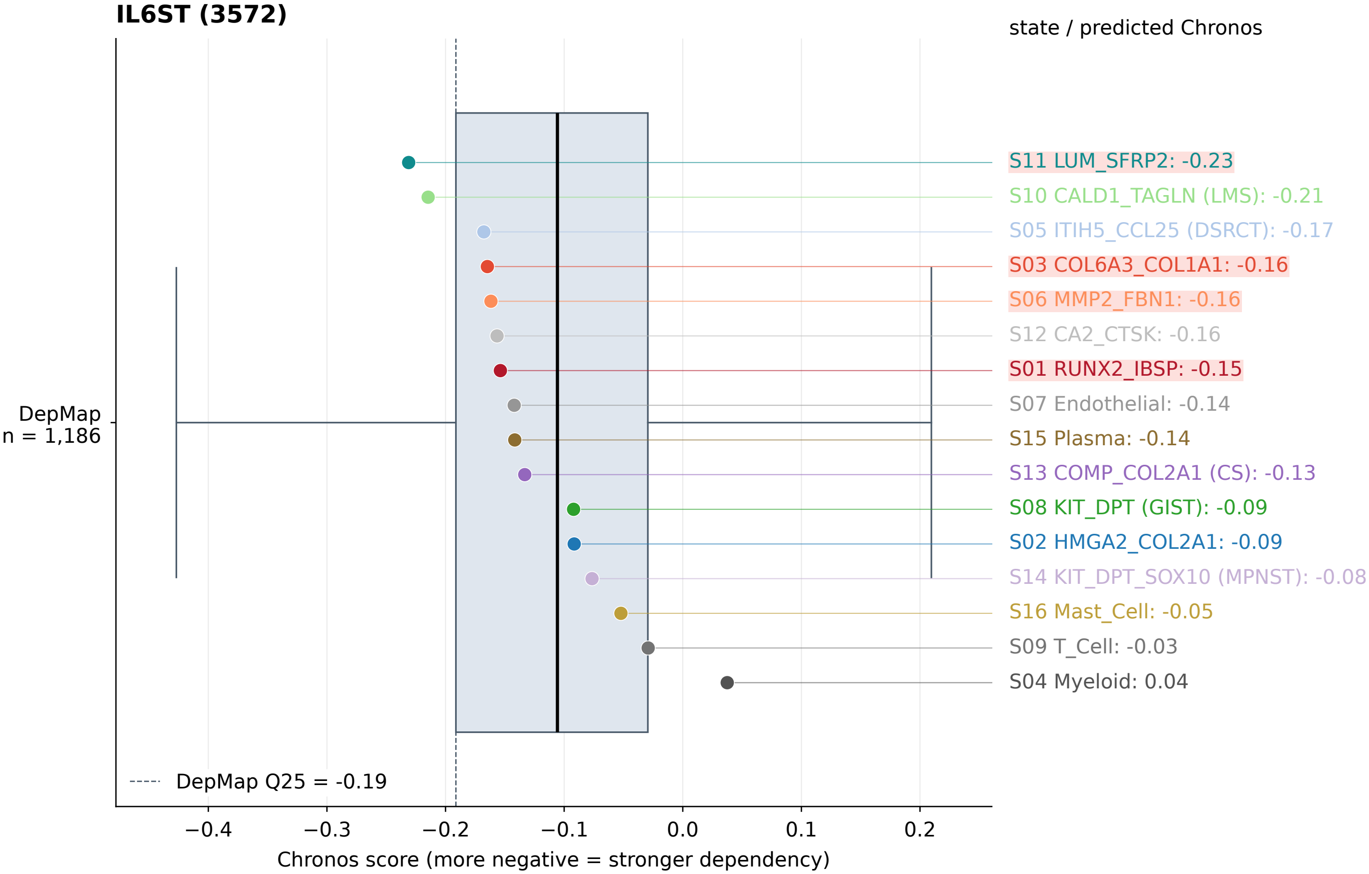

IL6ST (3572)
state / predicted Chronos
S11 LUM_SFRP2: -0.23
S10 CALD1_TAGLN (LMS): -0.21
S05 ITIH5_CCL25 (DSRCT): -0.17
S03 COL6A3_COL1A1: -0.16
S06 MMP2_FBN1: -0.16
S12 CA2_CTSK: -0.16
S01 RUNX2_IBSP: -0.15
S07 Endothelial: -0.14
S15 Plasma: -0.14
S13 COMP_COL2A1 (CS): -0.13
S08 KIT_DPT (GIST): -0.09
S02 HMGA2_COL2A1: -0.09
S14 KIT_DPT_SOX10 (MPNST): -0.08
S16 Mast_Cell: -0.05
S09 T_Cell: -0.03
S04 Myeloid: 0.04
DepMap
n = 1,186
DepMap Q25 = -0.19
−0.4
−0.3
−0.2
−0.1
0.0
0.1
0.2
Chronos score (more negative = stronger dependency)

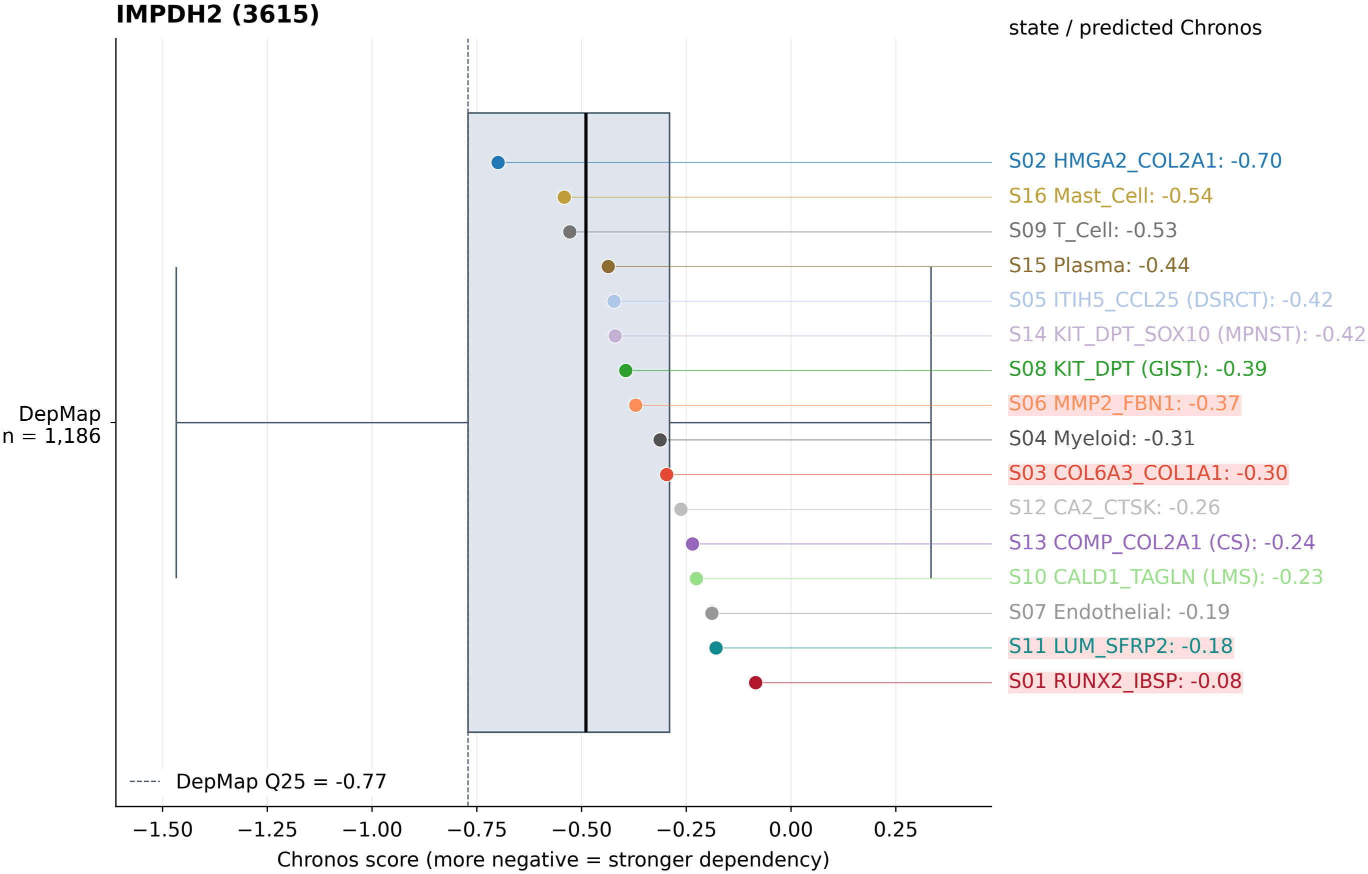

IMPDH2 (3615)
state / predicted Chronos
S02 HMGA2_COL2A1: -0.70
S16 Mast_Cell: -0.54
S09 T_Cell: -0.53
S15 Plasma: -0.44
S05 ITIH5_CCL25 (DSRCT): -0.42
S14 KIT_DPT_SOX10 (MPNST): -0.42
S08 KIT_DPT (GIST): -0.39
S06 MMP2_FBN1: -0.37
S04 Myeloid: -0.31
S03 COL6A3_COL1A1: -0.30
S12 CA2_CTSK: -0.26
S13 COMP_COL2A1 (CS): -0.24
S10 CALD1_TAGLN (LMS): -0.23
S07 Endothelial: -0.19
S11 LUM_SFRP2: -0.18
S01 RUNX2_IBSP: -0.08
DepMap
n = 1,186
DepMap Q25 = -0.77
−1.50 −1.25 −1.00 −0.75 −0.50 −0.25 0.00 0.25
Chronos score (more negative = stronger dependency)

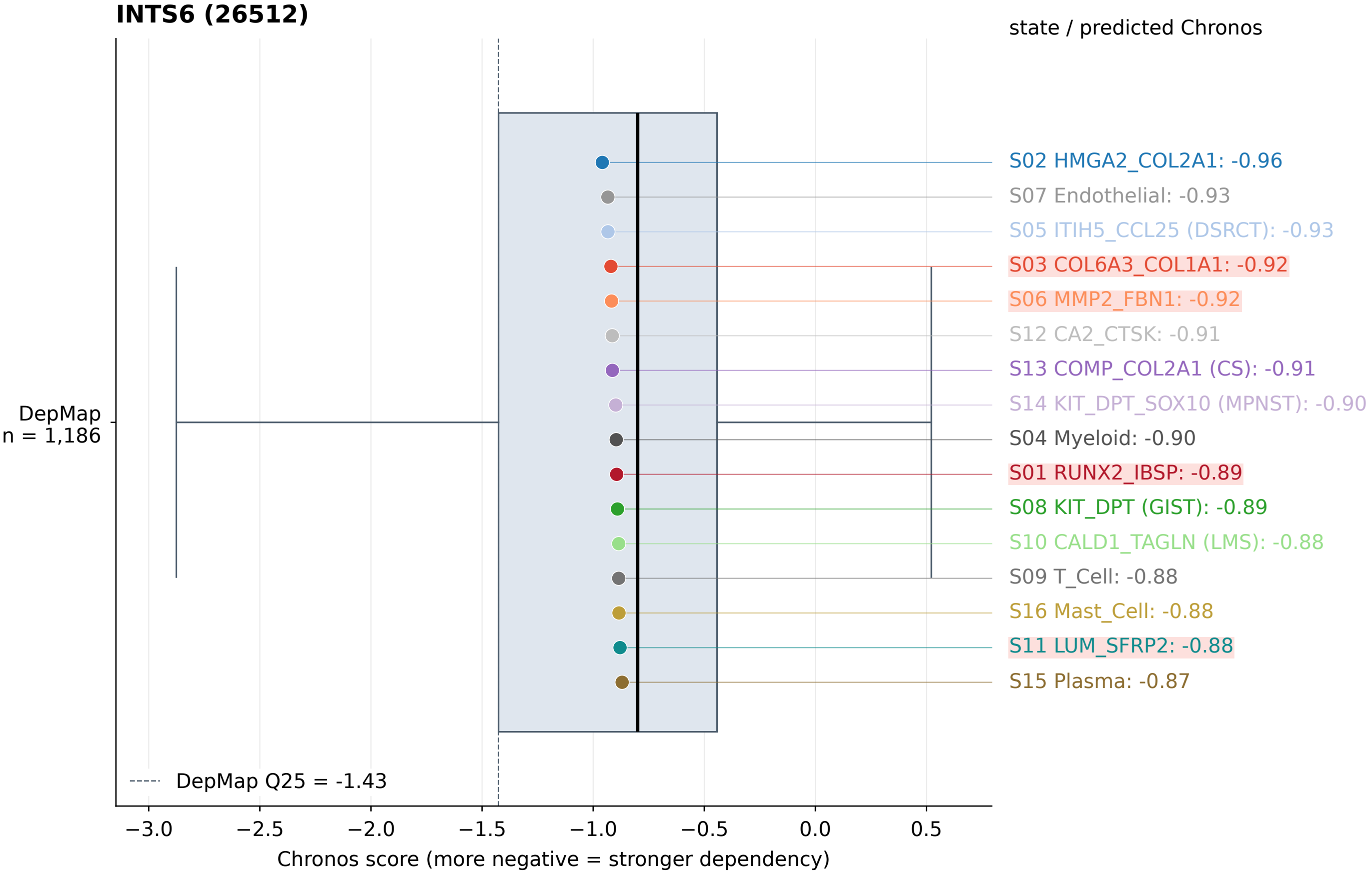

INTS6 (26512)
state / predicted Chronos
S02 HMGA2_COL2A1: -0.96
S07 Endothelial: -0.93
S05 ITIH5_CCL25 (DSRCT): -0.93
S03 COL6A3_COL1A1: -0.92
S06 MMP2_FBN1: -0.92
S12 CA2_CTSK: -0.91
S13 COMP_COL2A1 (CS): -0.91
S14 KIT_DPT_SOX10 (MPNST): -0.90
S04 Myeloid: -0.90
S01 RUNX2_IBSP: -0.89
S08 KIT_DPT (GIST): -0.89
S10 CALD1_TAGLN (LMS): -0.88
S09 T_Cell: -0.88
S16 Mast_Cell: -0.88
S11 LUM_SFRP2: -0.88
S15 Plasma: -0.87
DepMap
n = 1,186
DepMap Q25 = -1.43
−3.0 −2.5 −2.0 −1.5 −1.0 −0.5 0.0 0.5
Chronos score (more negative = stronger dependency)

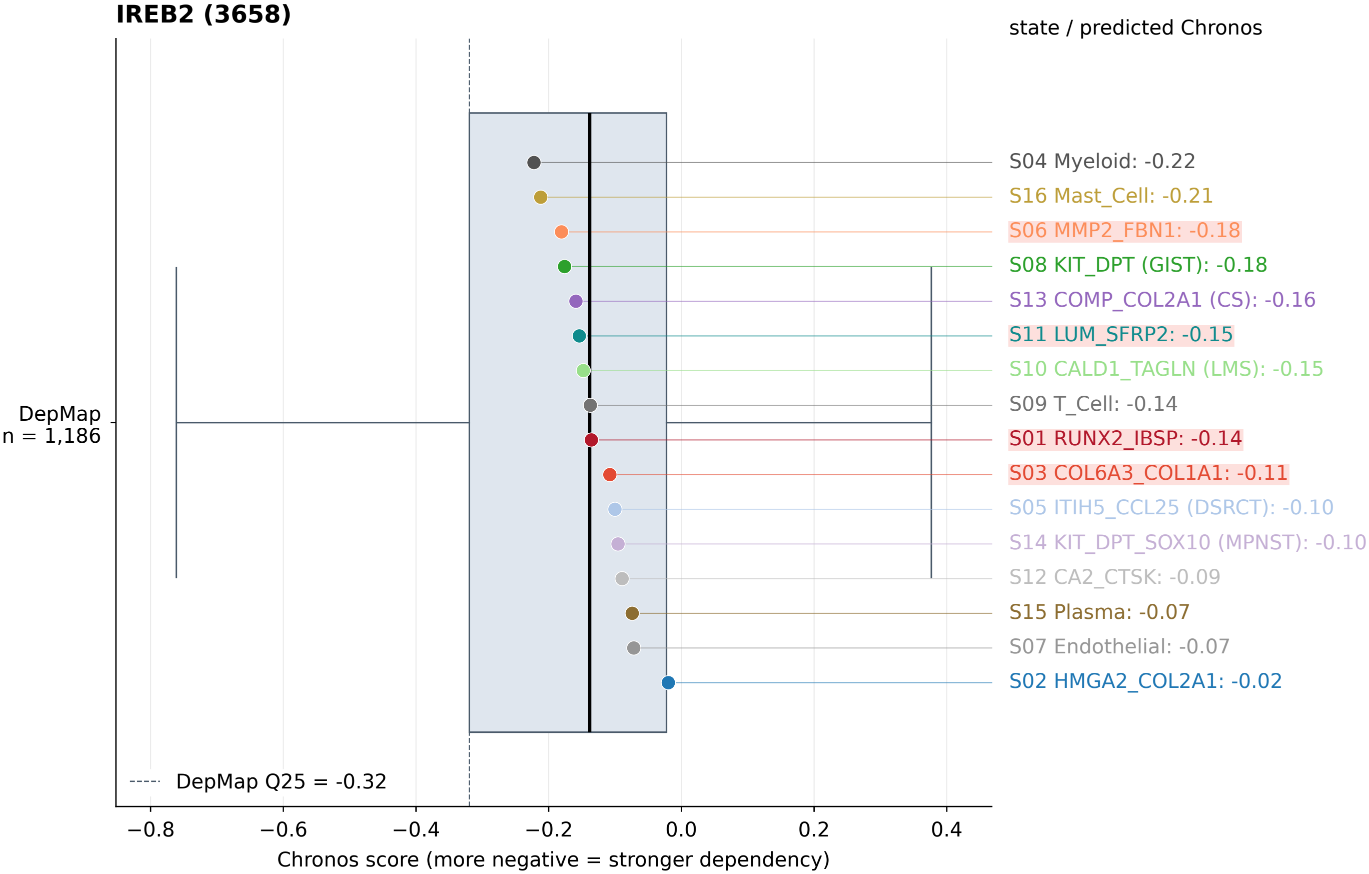

IREB2 (3658)
state / predicted Chronos
DepMap
n = 1,186
S04 Myeloid: -0.22
S16 Mast_Cell: -0.21
S06 MMP2_FBN1: -0.18
S08 KIT_DPT (GIST): -0.18
S13 COMP_COL2A1 (CS): -0.16
S11 LUM_SFRP2: -0.15
S10 CALD1_TAGLN (LMS): -0.15
S09 T_Cell: -0.14
S01 RUNX2_IBSP: -0.14
S03 COL6A3_COL1A1: -0.11
S05 ITIH5_CCL25 (DSRCT): -0.10
S14 KIT_DPT_SOX10 (MPNST): -0.10
S12 CA2_CTSK: -0.09
S15 Plasma: -0.07
S07 Endothelial: -0.07
S02 HMGA2_COL2A1: -0.02
DepMap Q25 = -0.32
−0.8 −0.6 −0.4 −0.2 0.0 0.2 0.4
Chronos score (more negative = stronger dependency)

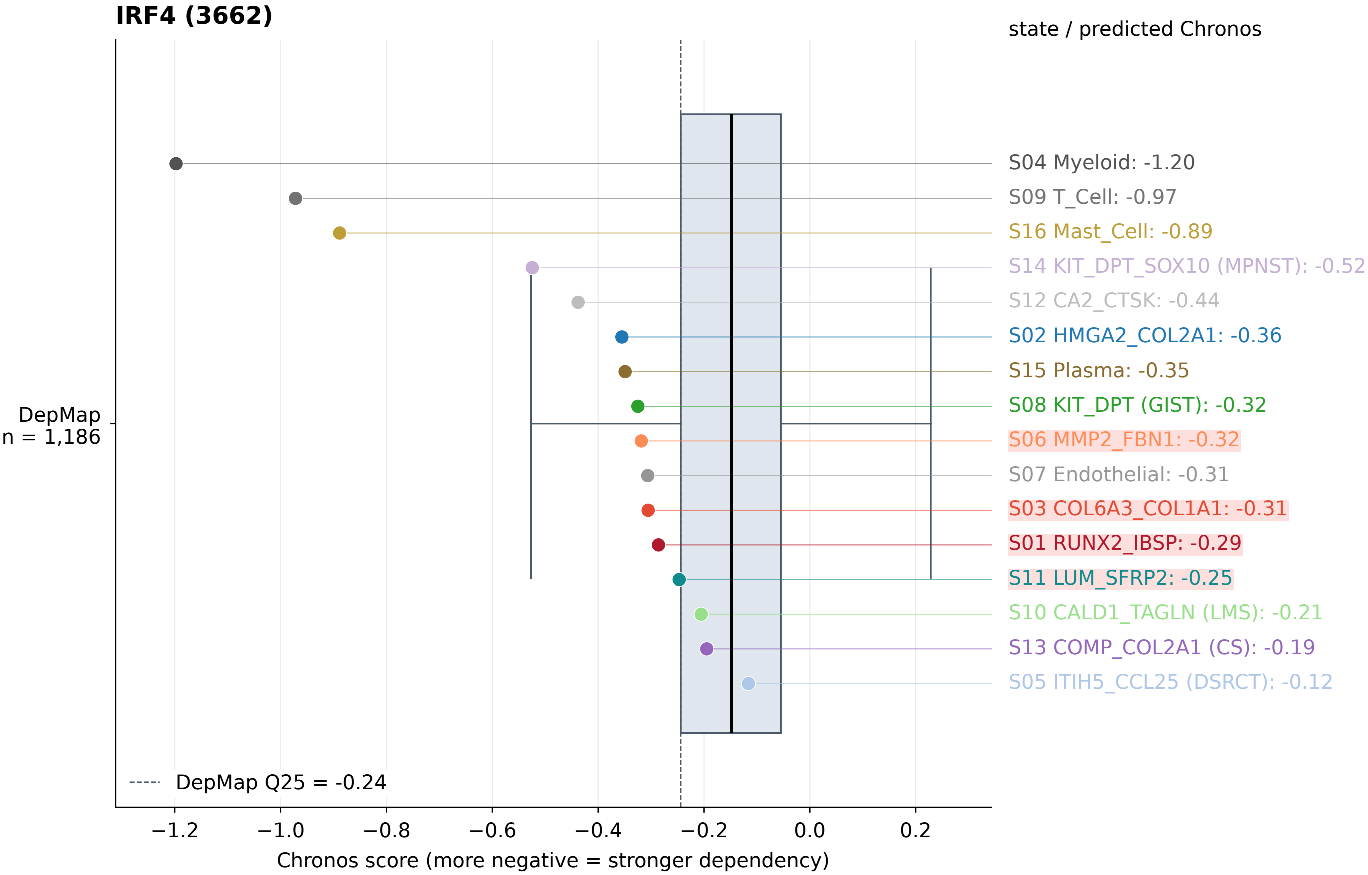

IRF4 (3662)
state / predicted Chronos
S04 Myeloid: -1.20
S09 T_Cell: -0.97
S16 Mast_Cell: -0.89
S14 KIT_DPT_SOX10 (MPNST): -0.52
S12 CA2_CTSK: -0.44
S02 HMGA2_COL2A1: -0.36
S15 Plasma: -0.35
S08 KIT_DPT (GIST): -0.32
S06 MMP2_FBN1: -0.32
S07 Endothelial: -0.31
S03 COL6A3_COL1A1: -0.31
S01 RUNX2_IBSP: -0.29
S11 LUM_SFRP2: -0.25
S10 CALD1_TAGLN (LMS): -0.21
S13 COMP_COL2A1 (CS): -0.19
S05 ITIH5_CCL25 (DSRCT): -0.12
DepMap
n = 1,186
DepMap Q25 = -0.24
−1.2
−1.0
−0.8
−0.6
−0.4
−0.2
0.0
0.2
Chronos score (more negative = stronger dependency)

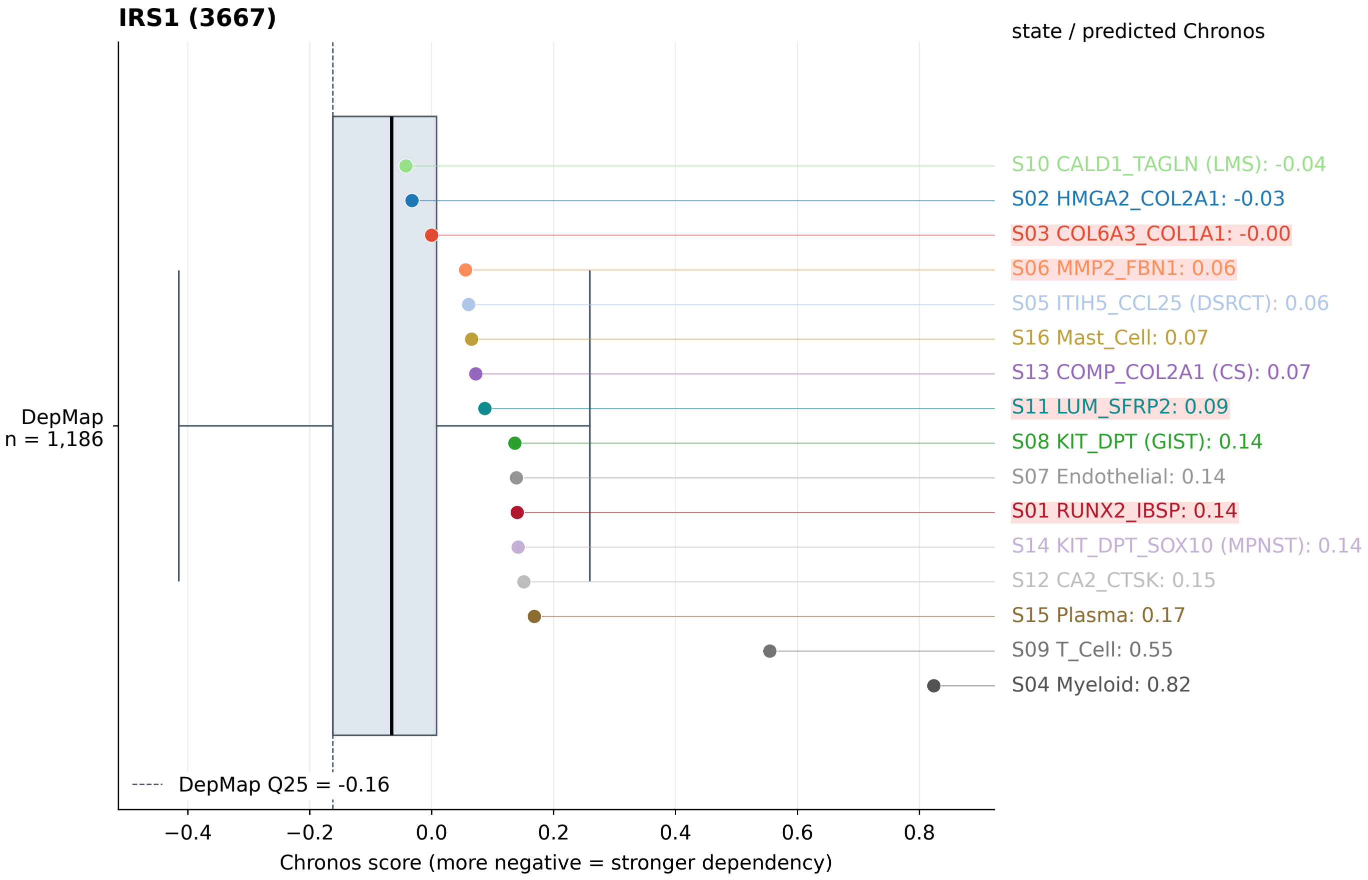

IRS1 (3667)
state / predicted Chronos
S10 CALD1_TAGLN (LMS): -0.04
S02 HMGA2_COL2A1: -0.03
S03 COL6A3_COL1A1: -0.00
S06 MMP2_FBN1: 0.06
S05 ITIH5_CCL25 (DSRCT): 0.06
S16 Mast_Cell: 0.07
S13 COMP_COL2A1 (CS): 0.07
S11 LUM_SFRP2: 0.09
S08 KIT_DPT (GIST): 0.14
S07 Endothelial: 0.14
S01 RUNX2_IBSP: 0.14
S14 KIT_DPT_SOX10 (MPNST): 0.14
S12 CA2_CTSK: 0.15
S15 Plasma: 0.17
S09 T_Cell: 0.55
S04 Myeloid: 0.82
DepMap
n = 1,186
DepMap Q25 = -0.16
−0.4
−0.2
0.0
0.2
0.4
0.6
0.8
Chronos score (more negative = stronger dependency)

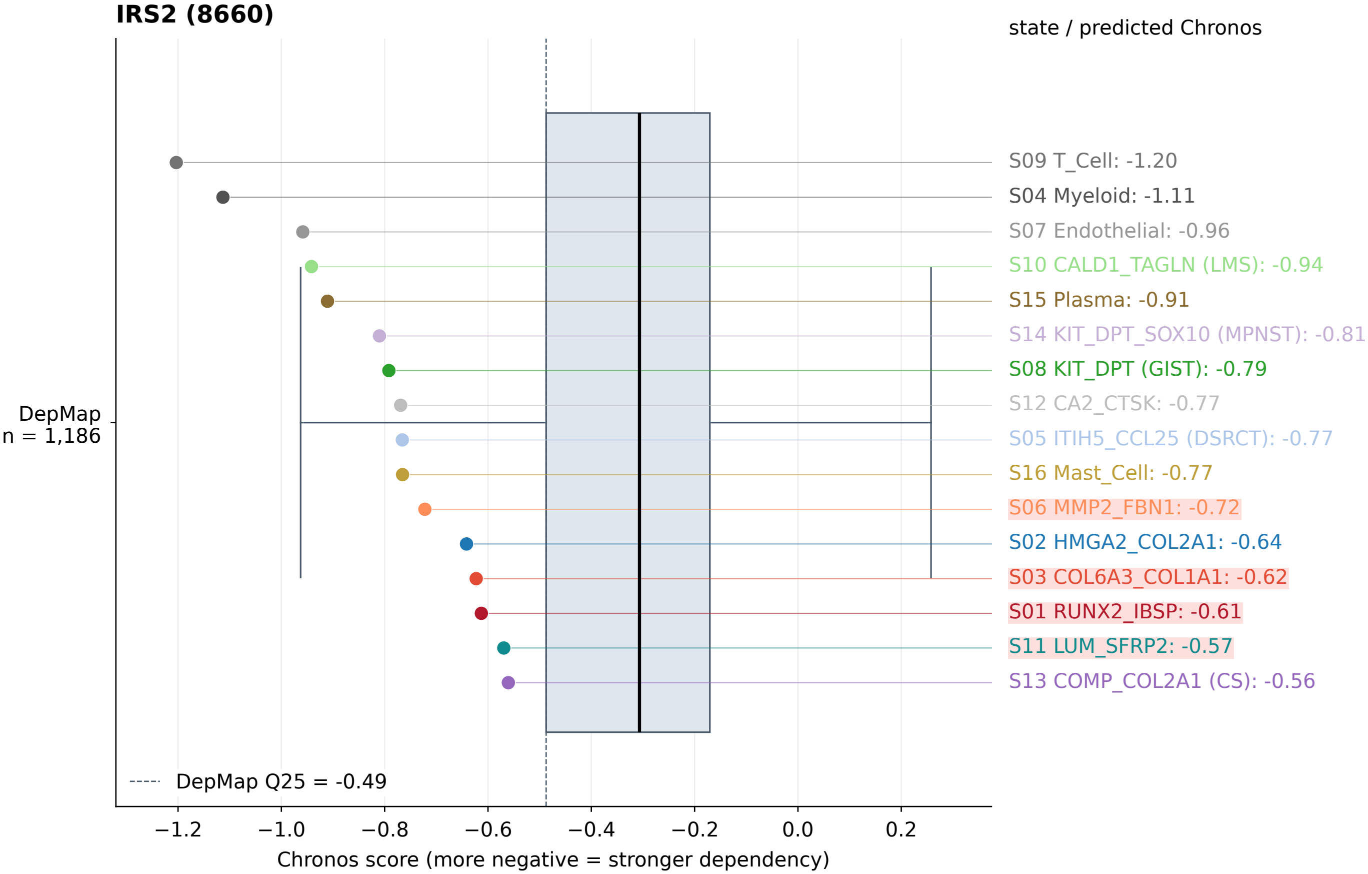

IRS2 (8660)
state / predicted Chronos
S09 T_Cell: -1.20
S04 Myeloid: -1.11
S07 Endothelial: -0.96
S10 CALD1_TAGLN (LMS): -0.94
S15 Plasma: -0.91
S14 KIT_DPT_SOX10 (MPNST): -0.81
S08 KIT_DPT (GIST): -0.79
S12 CA2_CTSK: -0.77
S05 ITIH5_CCL25 (DSRCT): -0.77
S16 Mast_Cell: -0.77
S06 MMP2_FBN1: -0.72
S02 HMGA2_COL2A1: -0.64
S03 COL6A3_COL1A1: -0.62
S01 RUNX2_IBSP: -0.61
S11 LUM_SFRP2: -0.57
S13 COMP_COL2A1 (CS): -0.56
DepMap
n = 1,186
DepMap Q25 = -0.49
−1.2 −1.0 −0.8 −0.6 −0.4 −0.2 0.0 0.2
Chronos score (more negative = stronger dependency)

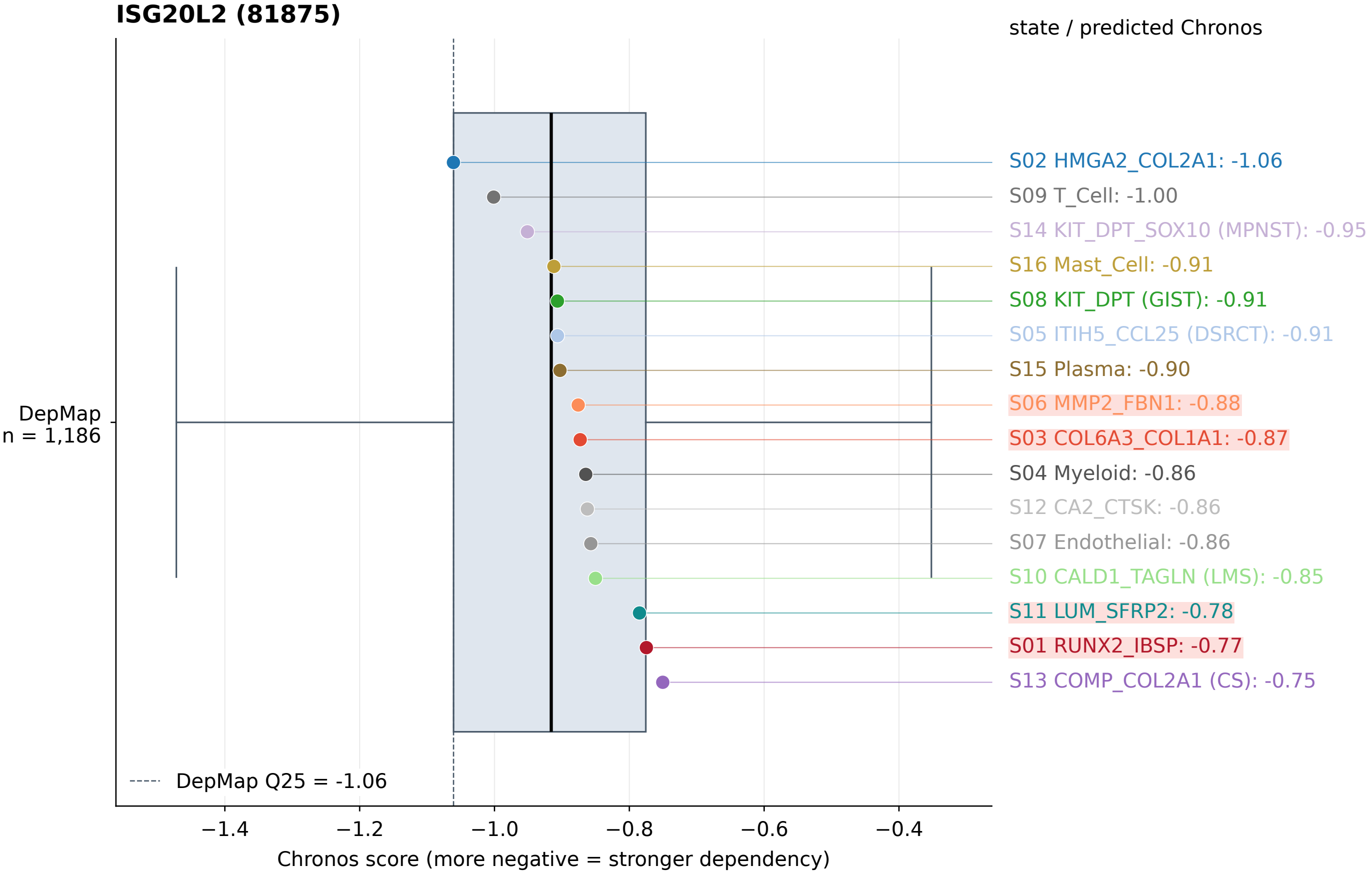

ISG20L2 (81875)
state / predicted Chronos
S02 HMGA2_COL2A1: -1.06
S09 T_Cell: -1.00
S14 KIT_DPT_SOX10 (MPNST): -0.95
S16 Mast_Cell: -0.91
S08 KIT_DPT (GIST): -0.91
S05 ITIH5_CCL25 (DSRCT): -0.91
S15 Plasma: -0.90
S06 MMP2_FBN1: -0.88
S03 COL6A3_COL1A1: -0.87
S04 Myeloid: -0.86
S12 CA2_CTSK: -0.86
S07 Endothelial: -0.86
S10 CALD1_TAGLN (LMS): -0.85
S11 LUM_SFRP2: -0.78
S01 RUNX2_IBSP: -0.77
S13 COMP_COL2A1 (CS): -0.75
DepMap
n = 1,186
DepMap Q25 = -1.06
−1.4
−1.2
−1.0
−0.8
−0.6
−0.4
Chronos score (more negative = stronger dependency)

### ITGA3 (3675)

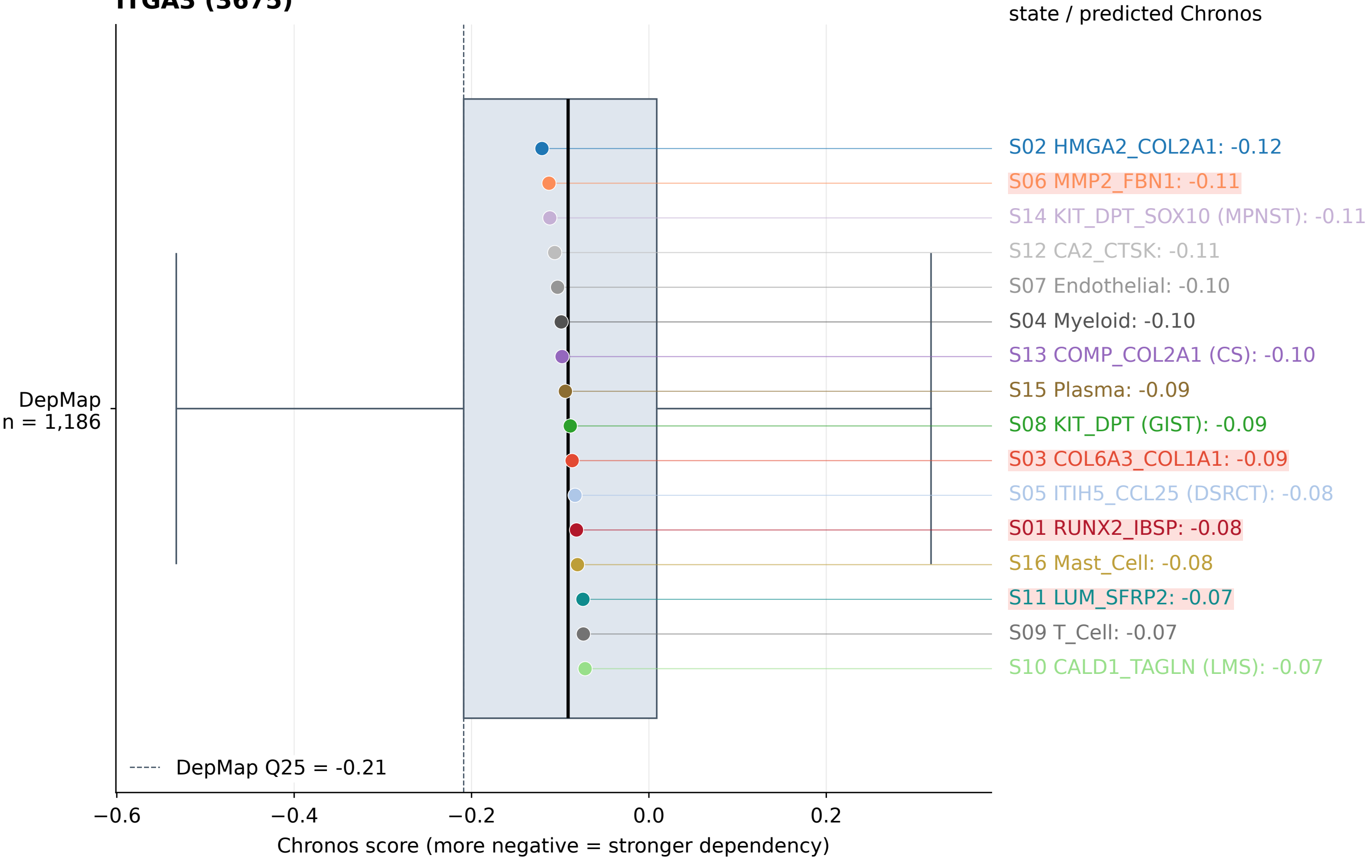

state / predicted Chronos
S02 HMGA2_COL2A1: -0.12
S06 MMP2_FBN1: -0.11
S14 KIT_DPT_SOX10 (MPNST): -0.11
S12 CA2_CTSK: -0.11
S07 Endothelial: -0.10
S04 Myeloid: -0.10
S13 COMP_COL2A1 (CS): -0.10
S15 Plasma: -0.09
S08 KIT_DPT (GIST): -0.09
S03 COL6A3_COL1A1: -0.09
S05 ITIH5_CCL25 (DSRCT): -0.08
S01 RUNX2_IBSP: -0.08
S16 Mast_Cell: -0.08
S11 LUM_SFRP2: -0.07
S09 T_Cell: -0.07
S10 CALD1_TAGLN (LMS): -0.07
DepMap
n = 1,186
DepMap Q25 = -0.21
−0.6
−0.4
−0.2
0.0
0.2
Chronos score (more negative = stronger dependency)

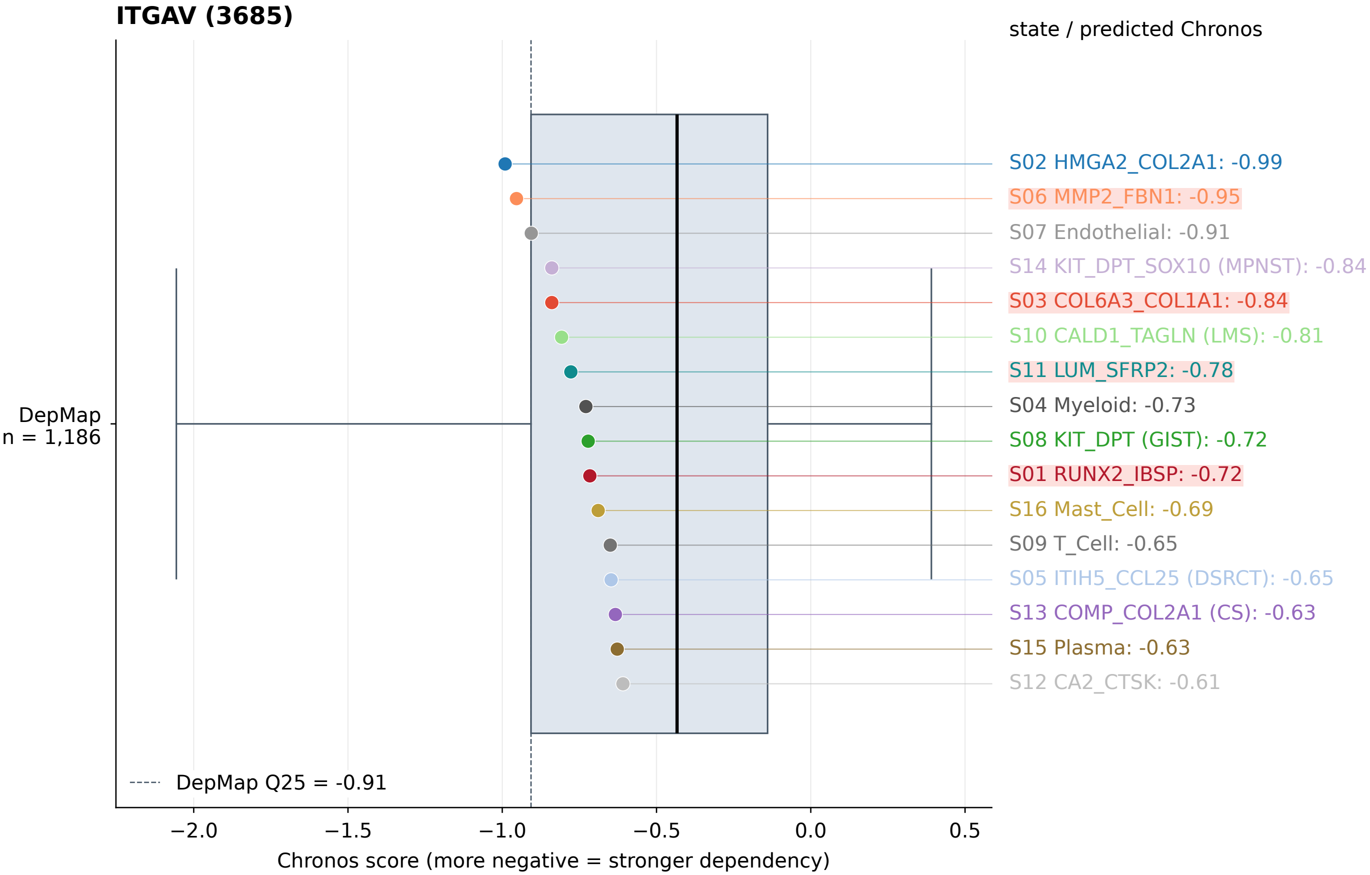

ITGAV (3685)
state / predicted Chronos
S02 HMGA2_COL2A1: -0.99
S06 MMP2_FBN1: -0.95
S07 Endothelial: -0.91
S14 KIT_DPT_SOX10 (MPNST): -0.84
S03 COL6A3_COL1A1: -0.84
S10 CALD1_TAGLN (LMS): -0.81
S11 LUM_SFRP2: -0.78
S04 Myeloid: -0.73
S08 KIT_DPT (GIST): -0.72
S01 RUNX2_IBSP: -0.72
S16 Mast_Cell: -0.69
S09 T_Cell: -0.65
S05 ITIH5_CCL25 (DSRCT): -0.65
S13 COMP_COL2A1 (CS): -0.63
S15 Plasma: -0.63
S12 CA2_CTSK: -0.61
DepMap
n = 1,186
DepMap Q25 = -0.91
−2.0
−1.5
−1.0
−0.5
0.0
0.5
Chronos score (more negative = stronger dependency)

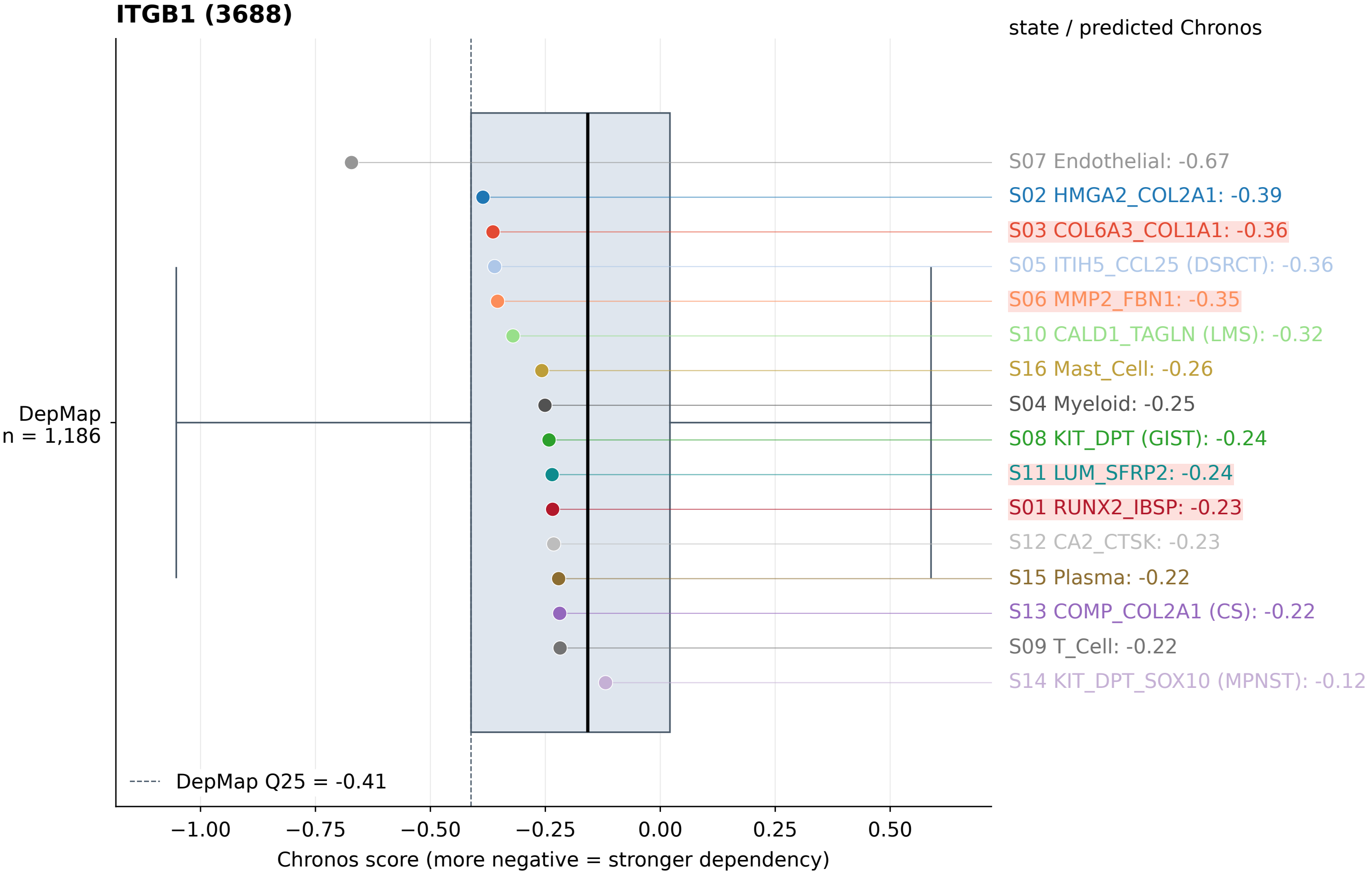

ITGB1 (3688)
state / predicted Chronos
S07 Endothelial: -0.67
S02 HMGA2_COL2A1: -0.39
S03 COL6A3_COL1A1: -0.36
S05 ITIH5_CCL25 (DSRCT): -0.36
S06 MMP2_FBN1: -0.35
S10 CALD1_TAGLN (LMS): -0.32
S16 Mast_Cell: -0.26
S04 Myeloid: -0.25
S08 KIT_DPT (GIST): -0.24
S11 LUM_SFRP2: -0.24
S01 RUNX2_IBSP: -0.23
S12 CA2_CTSK: -0.23
S15 Plasma: -0.22
S13 COMP_COL2A1 (CS): -0.22
S09 T_Cell: -0.22
S14 KIT_DPT_SOX10 (MPNST): -0.12
DepMap
n = 1,186
DepMap Q25 = -0.41
−1.00 −0.75 −0.50 −0.25 0.00 0.25 0.50
Chronos score (more negative = stronger dependency)

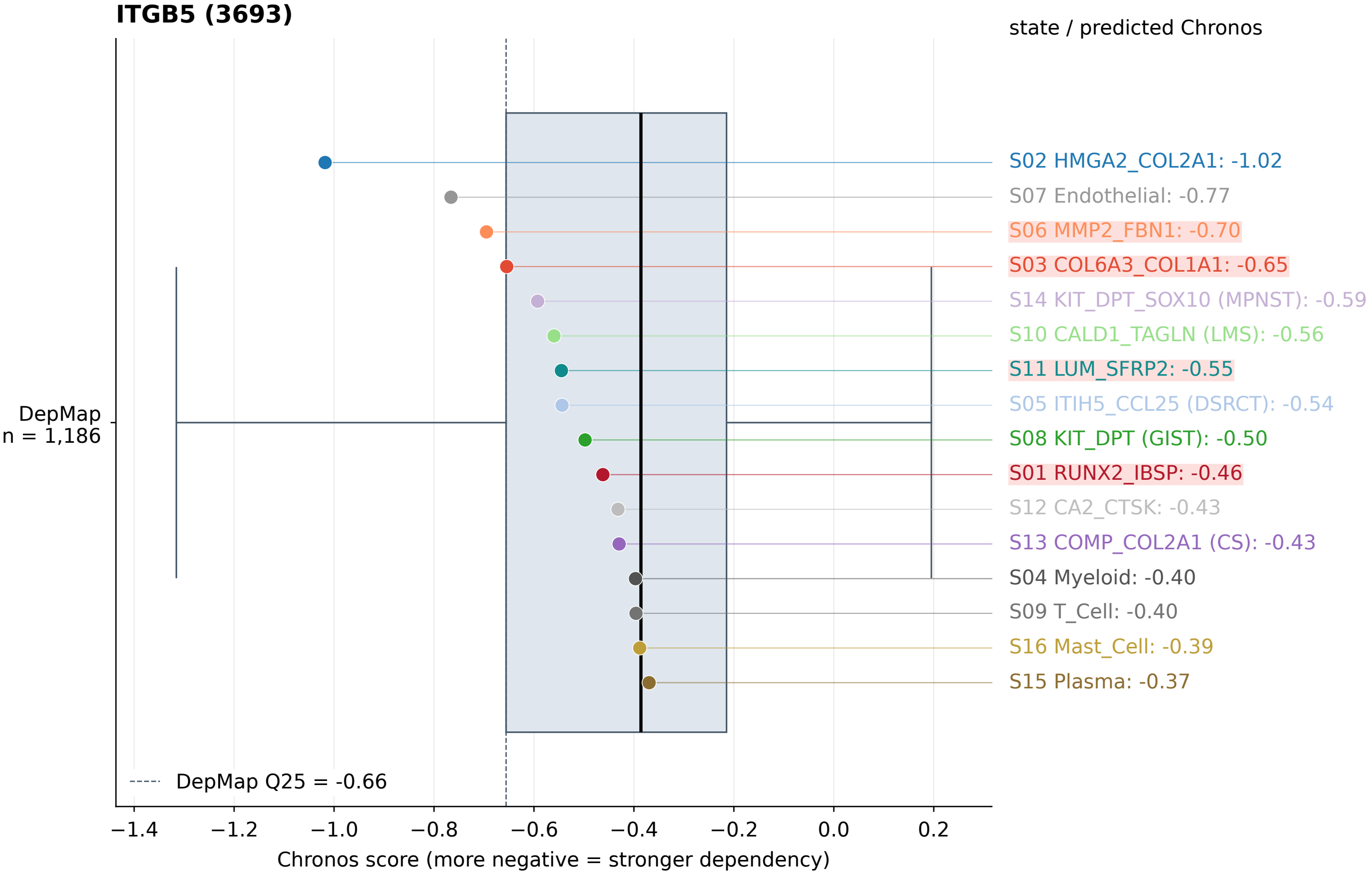

ITGB5 (3693)
state / predicted Chronos
S02 HMGA2_COL2A1: -1.02
S07 Endothelial: -0.77
S06 MMP2_FBN1: -0.70
S03 COL6A3_COL1A1: -0.65
S14 KIT_DPT_SOX10 (MPNST): -0.59
S10 CALD1_TAGLN (LMS): -0.56
S11 LUM_SFRP2: -0.55
S05 ITIH5_CCL25 (DSRCT): -0.54
S08 KIT_DPT (GIST): -0.50
S01 RUNX2_IBSP: -0.46
S12 CA2_CTSK: -0.43
S13 COMP_COL2A1 (CS): -0.43
S04 Myeloid: -0.40
S09 T_Cell: -0.40
S16 Mast_Cell: -0.39
S15 Plasma: -0.37
DepMap
n = 1,186
DepMap Q25 = -0.66
−1.4 −1.2 −1.0 −0.8 −0.6 −0.4 −0.2 0.0 0.2
Chronos score (more negative = stronger dependency)

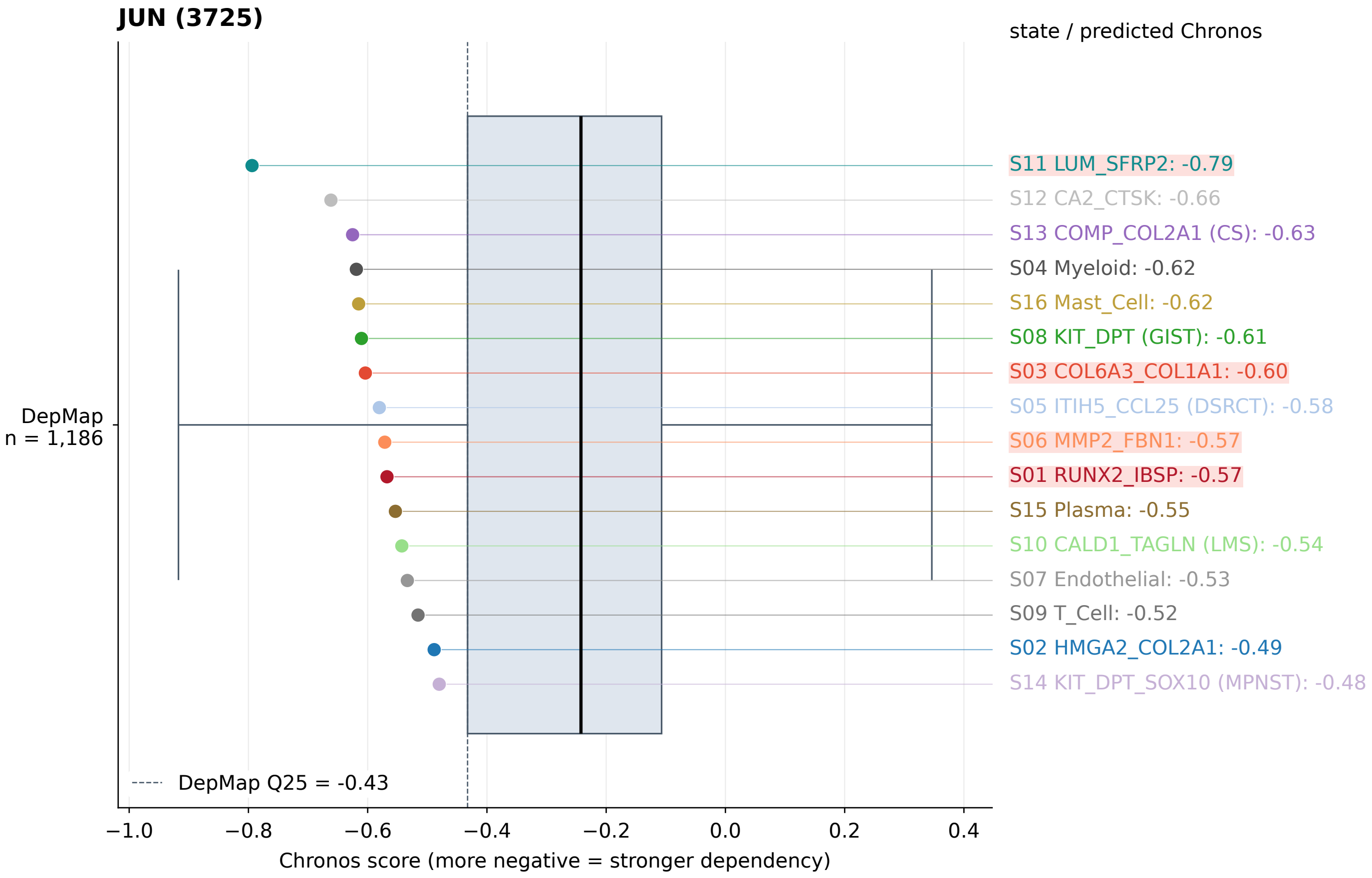

JUN (3725)
state / predicted Chronos
S11 LUM_SFRP2: -0.79
S12 CA2_CTSK: -0.66
S13 COMP_COL2A1 (CS): -0.63
S04 Myeloid: -0.62
S16 Mast_Cell: -0.62
S08 KIT_DPT (GIST): -0.61
S03 COL6A3_COL1A1: -0.60
S05 ITIH5_CCL25 (DSRCT): -0.58
S06 MMP2_FBN1: -0.57
S01 RUNX2_IBSP: -0.57
S15 Plasma: -0.55
S10 CALD1_TAGLN (LMS): -0.54
S07 Endothelial: -0.53
S09 T_Cell: -0.52
S02 HMGA2_COL2A1: -0.49
S14 KIT_DPT_SOX10 (MPNST): -0.48
DepMap
n = 1,186
DepMap Q25 = -0.43
−1.0 −0.8 −0.6 −0.4 −0.2 0.0 0.2 0.4
Chronos score (more negative = stronger dependency)

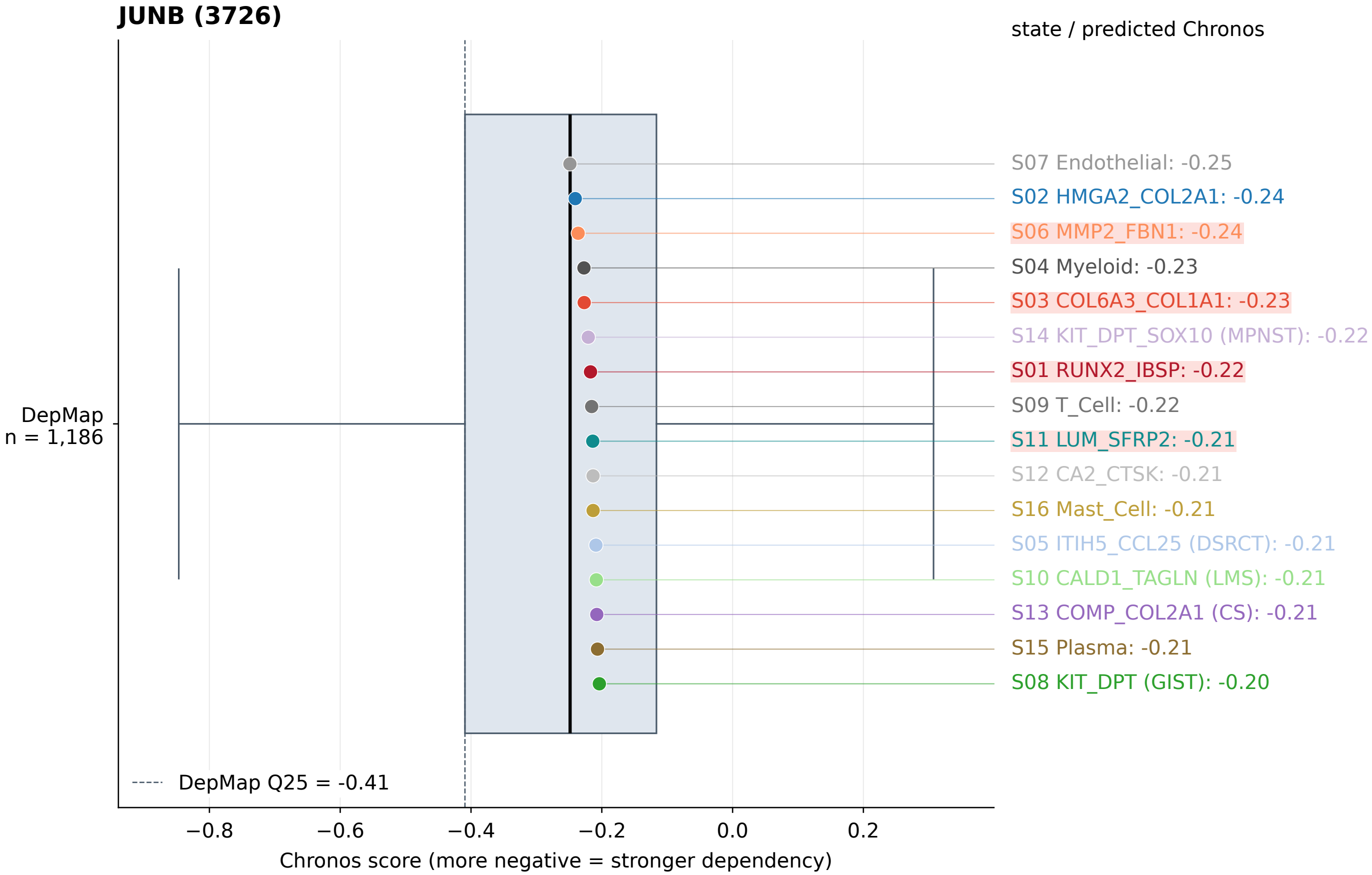

JUNB (3726)
state / predicted Chronos
S07 Endothelial: -0.25
S02 HMGA2_COL2A1: -0.24
S06 MMP2_FBN1: -0.24
S04 Myeloid: -0.23
S03 COL6A3_COL1A1: -0.23
S14 KIT_DPT_SOX10 (MPNST): -0.22
S01 RUNX2_IBSP: -0.22
S09 T_Cell: -0.22
S11 LUM_SFRP2: -0.21
S12 CA2_CTSK: -0.21
S16 Mast_Cell: -0.21
S05 ITIH5_CCL25 (DSRCT): -0.21
S10 CALD1_TAGLN (LMS): -0.21
S13 COMP_COL2A1 (CS): -0.21
S15 Plasma: -0.21
S08 KIT_DPT (GIST): -0.20
DepMap
n = 1,186
DepMap Q25 = -0.41
−0.8
−0.6
−0.4
−0.2
0.0
0.2
Chronos score (more negative = stronger dependency)

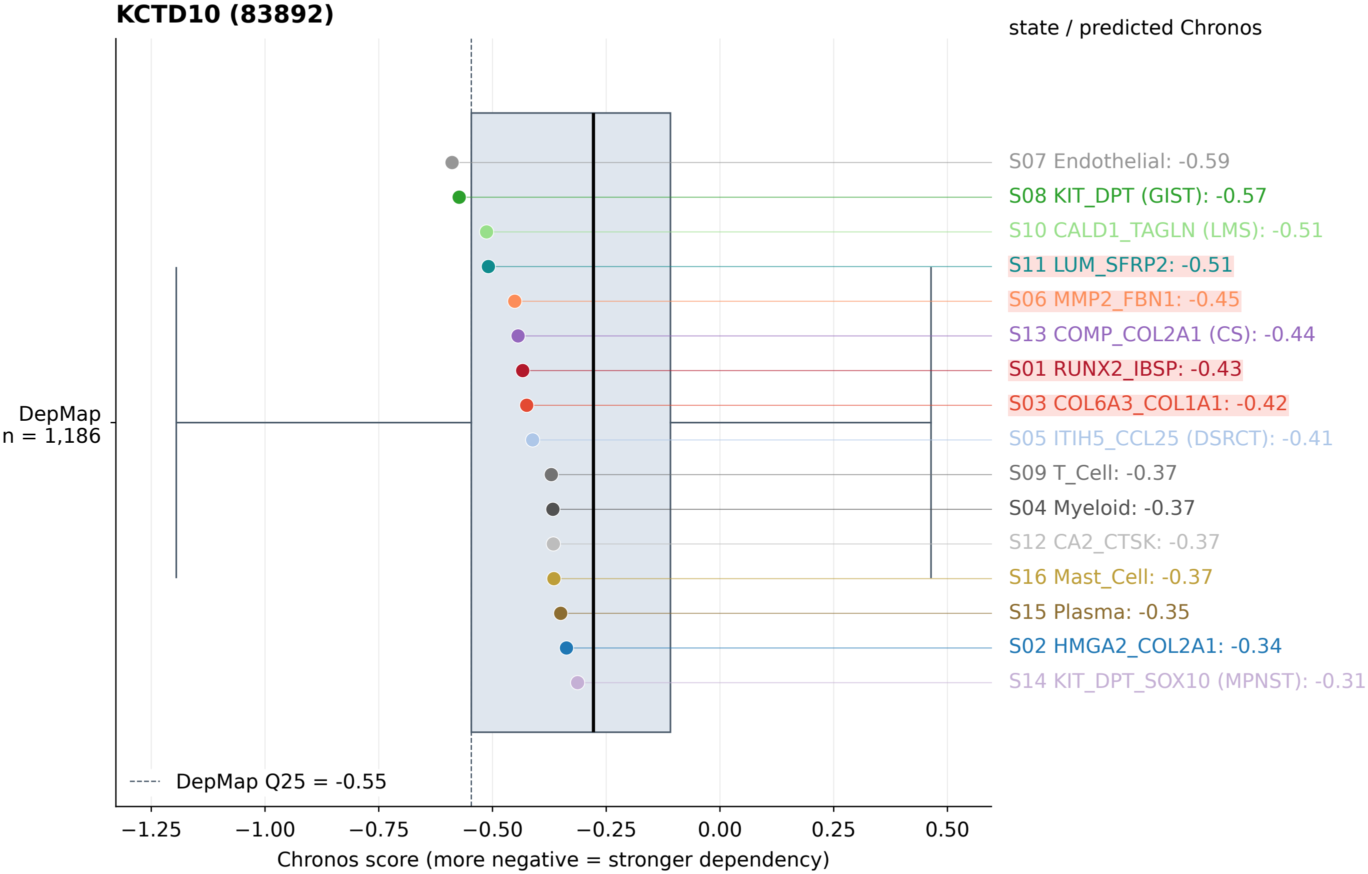

KCTD10 (83892)
state / predicted Chronos
S07 Endothelial: -0.59
S08 KIT_DPT (GIST): -0.57
S10 CALD1_TAGLN (LMS): -0.51
S11 LUM_SFRP2: -0.51
S06 MMP2_FBN1: -0.45
S13 COMP_COL2A1 (CS): -0.44
S01 RUNX2_IBSP: -0.43
S03 COL6A3_COL1A1: -0.42
S05 ITIH5_CCL25 (DSRCT): -0.41
S09 T_Cell: -0.37
S04 Myeloid: -0.37
S12 CA2_CTSK: -0.37
S16 Mast_Cell: -0.37
S15 Plasma: -0.35
S02 HMGA2_COL2A1: -0.34
S14 KIT_DPT_SOX10 (MPNST): -0.31
DepMap
n = 1,186
DepMap Q25 = -0.55
−1.25 −1.00 −0.75 −0.50 −0.25 0.00 0.25 0.50
Chronos score (more negative = stronger dependency)

### KCTD5 (54442)

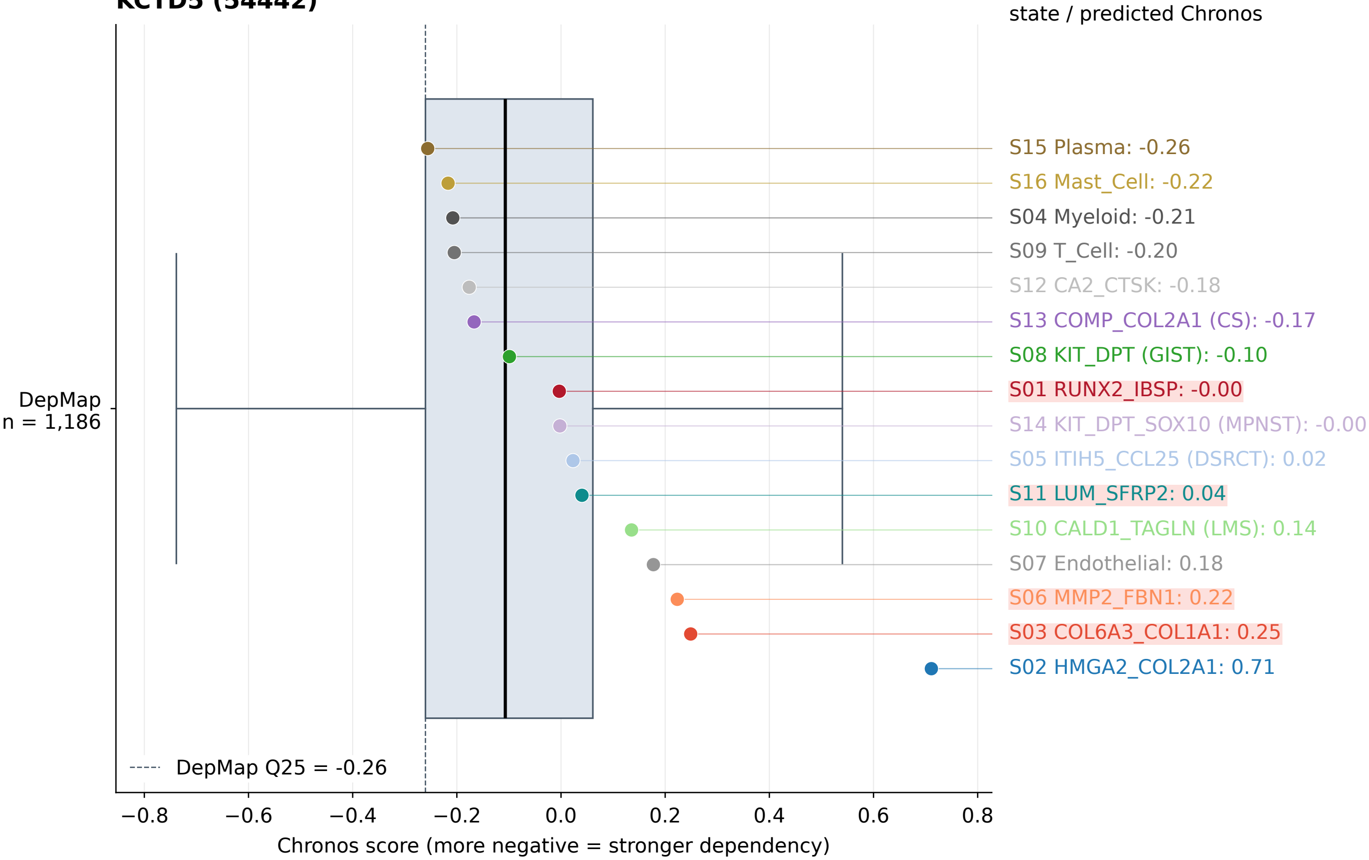

state / predicted Chronos
S15 Plasma: -0.26
S16 Mast_Cell: -0.22
S04 Myeloid: -0.21
S09 T_Cell: -0.20
S12 CA2_CTSK: -0.18
S13 COMP_COL2A1 (CS): -0.17
S08 KIT_DPT (GIST): -0.10
S01 RUNX2_IBSP: -0.00
S14 KIT_DPT_SOX10 (MPNST): -0.00
S05 ITIH5_CCL25 (DSRCT): 0.02
S11 LUM_SFRP2: 0.04
S10 CALD1_TAGLN (LMS): 0.14
S07 Endothelial: 0.18
S06 MMP2_FBN1: 0.22
S03 COL6A3_COL1A1: 0.25
S02 HMGA2_COL2A1: 0.71
DepMap
n = 1,186
DepMap Q25 = -0.26
−0.8 −0.6 −0.4 −0.2 0.0 0.2 0.4 0.6 0.8
Chronos score (more negative = stronger dependency)

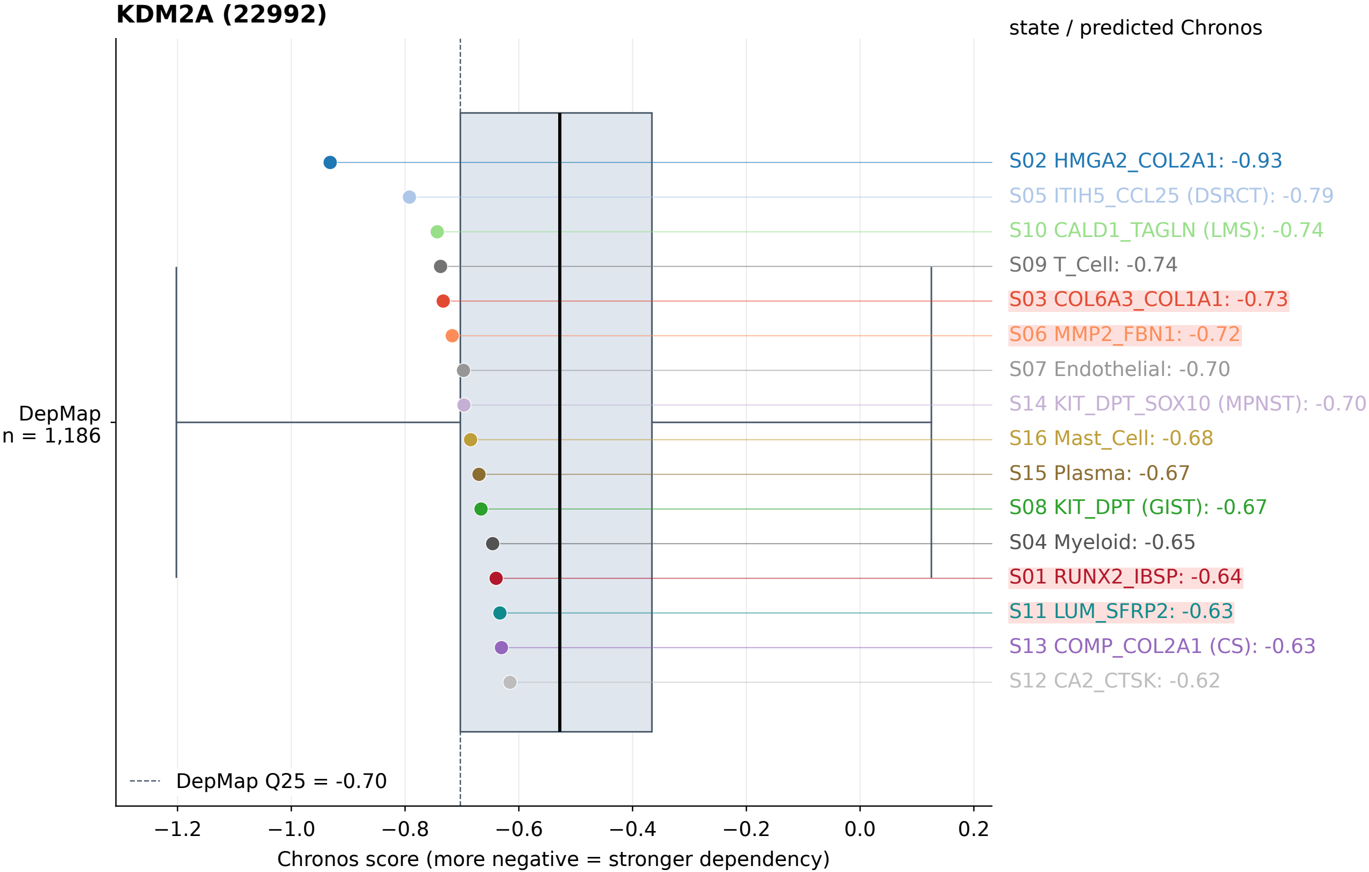

KDM2A (22992)
state / predicted Chronos
S02 HMGA2_COL2A1: -0.93
S05 ITIH5_CCL25 (DSRCT): -0.79
S10 CALD1_TAGLN (LMS): -0.74
S09 T_Cell: -0.74
S03 COL6A3_COL1A1: -0.73
S06 MMP2_FBN1: -0.72
S07 Endothelial: -0.70
S14 KIT_DPT_SOX10 (MPNST): -0.70
S16 Mast_Cell: -0.68
S15 Plasma: -0.67
S08 KIT_DPT (GIST): -0.67
S04 Myeloid: -0.65
S01 RUNX2_IBSP: -0.64
S11 LUM_SFRP2: -0.63
S13 COMP_COL2A1 (CS): -0.63
S12 CA2_CTSK: -0.62
DepMap
n = 1,186
DepMap Q25 = -0.70
−1.2 −1.0 −0.8 −0.6 −0.4 −0.2 0.0 0.2
Chronos score (more negative = stronger dependency)

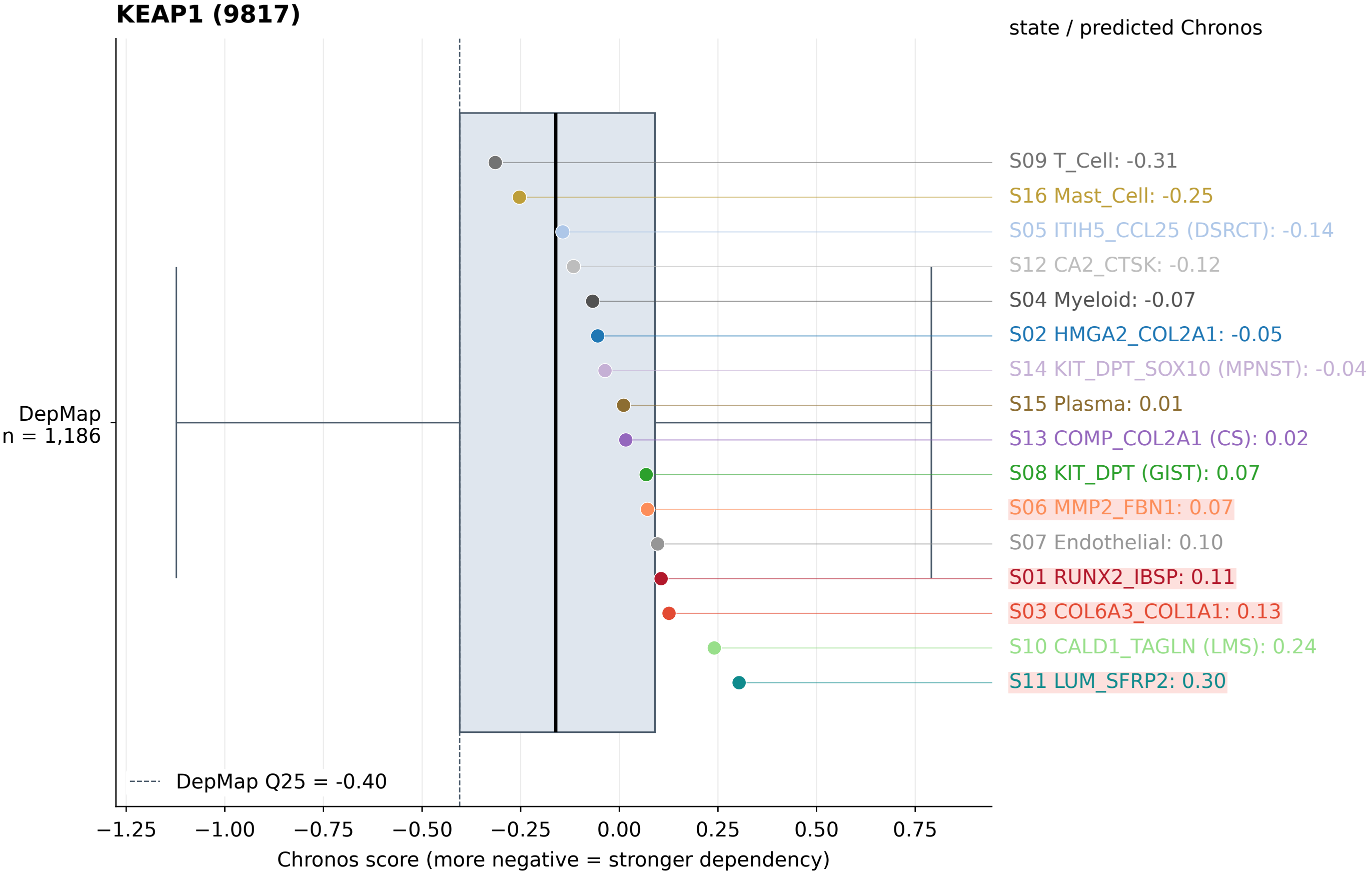

KEAP1 (9817)
state / predicted Chronos
S09 T_Cell: -0.31
S16 Mast_Cell: -0.25
S05 ITIH5_CCL25 (DSRCT): -0.14
S12 CA2_CTSK: -0.12
S04 Myeloid: -0.07
S02 HMGA2_COL2A1: -0.05
S14 KIT_DPT_SOX10 (MPNST): -0.04
S15 Plasma: 0.01
S13 COMP_COL2A1 (CS): 0.02
S08 KIT_DPT (GIST): 0.07
S06 MMP2_FBN1: 0.07
S07 Endothelial: 0.10
S01 RUNX2_IBSP: 0.11
S03 COL6A3_COL1A1: 0.13
S10 CALD1_TAGLN (LMS): 0.24
S11 LUM_SFRP2: 0.30
DepMap
n = 1,186
DepMap Q25 = -0.40
−1.25
−1.00
−0.75
−0.50
−0.25
0.00
0.25
0.50
0.75
Chronos score (more negative = stronger dependency)

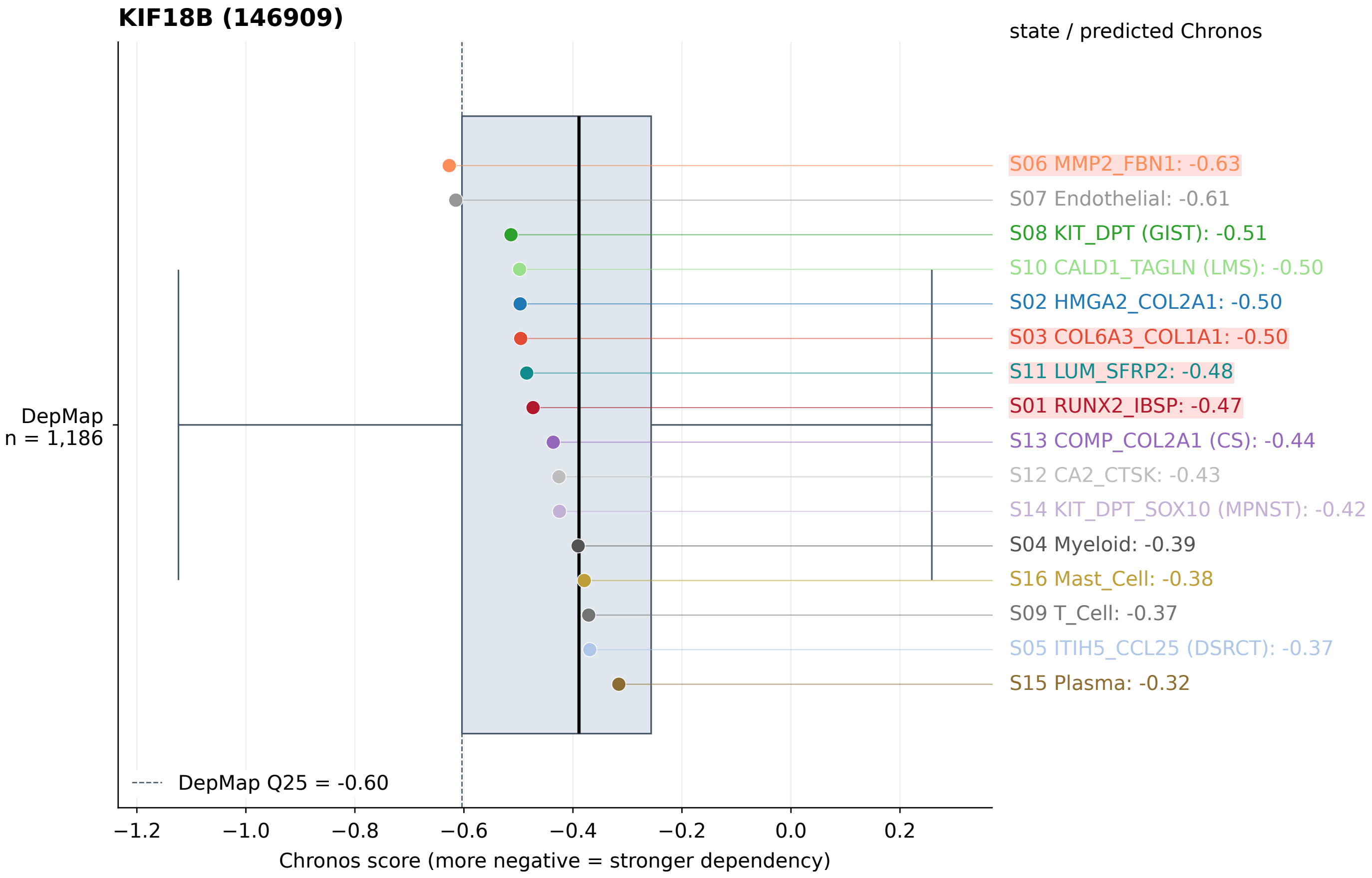

KIF18B (146909)
state / predicted Chronos
S06 MMP2_FBN1: -0.63
S07 Endothelial: -0.61
S08 KIT_DPT (GIST): -0.51
S10 CALD1_TAGLN (LMS): -0.50
S02 HMGA2_COL2A1: -0.50
S03 COL6A3_COL1A1: -0.50
S11 LUM_SFRP2: -0.48
S01 RUNX2_IBSP: -0.47
S13 COMP_COL2A1 (CS): -0.44
S12 CA2_CTSK: -0.43
S14 KIT_DPT_SOX10 (MPNST): -0.42
S04 Myeloid: -0.39
S16 Mast_Cell: -0.38
S09 T_Cell: -0.37
S05 ITIH5_CCL25 (DSRCT): -0.37
S15 Plasma: -0.32
DepMap
n = 1,186
DepMap Q25 = -0.60
−1.2 −1.0 −0.8 −0.6 −0.4 −0.2 0.0 0.2
Chronos score (more negative = stronger dependency)

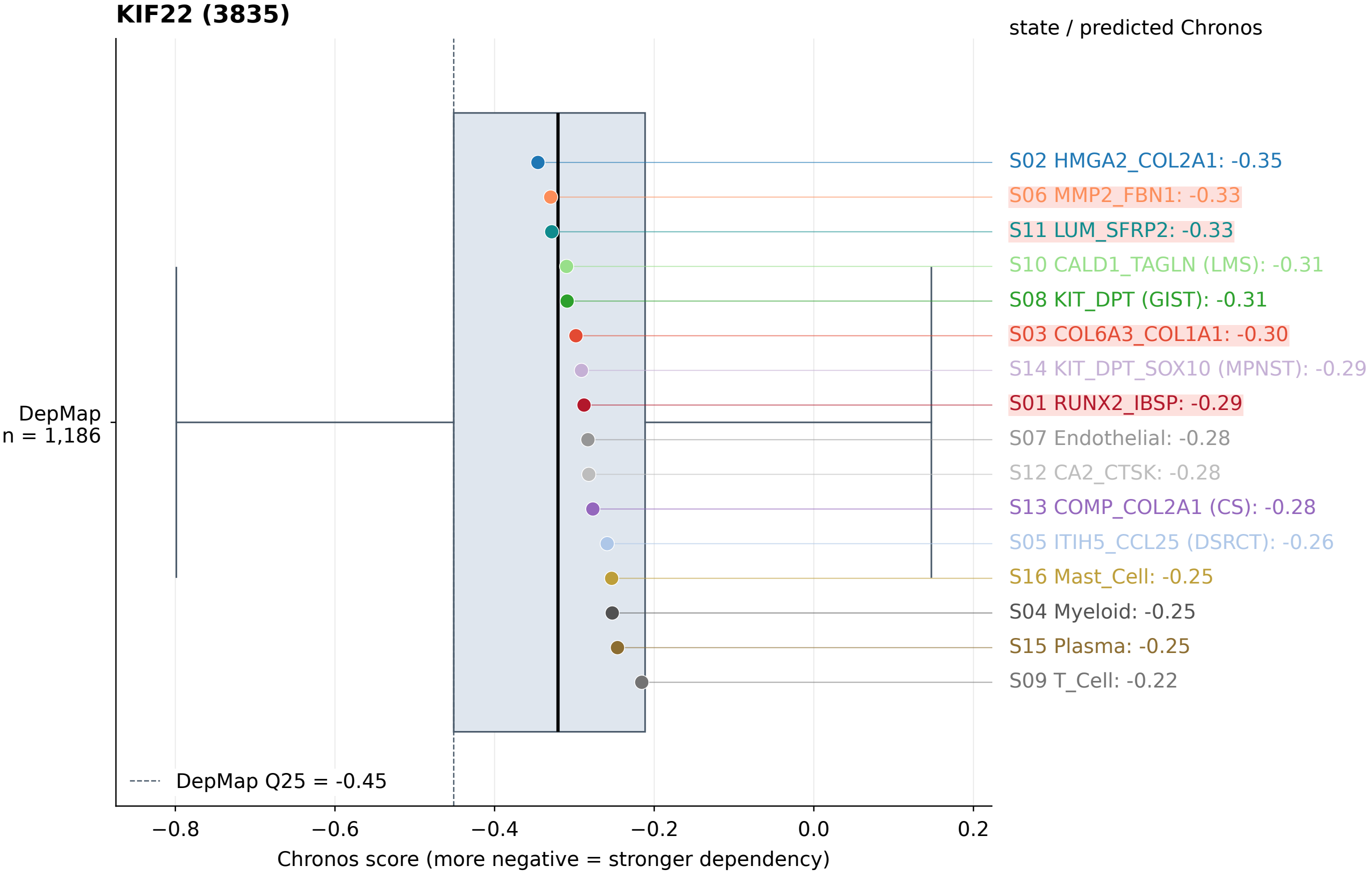

KIF22 (3835)
state / predicted Chronos
S02 HMGA2_COL2A1: -0.35
S06 MMP2_FBN1: -0.33
S11 LUM_SFRP2: -0.33
S10 CALD1_TAGLN (LMS): -0.31
S08 KIT_DPT (GIST): -0.31
S03 COL6A3_COL1A1: -0.30
S14 KIT_DPT_SOX10 (MPNST): -0.29
S01 RUNX2_IBSP: -0.29
S07 Endothelial: -0.28
S12 CA2_CTSK: -0.28
S13 COMP_COL2A1 (CS): -0.28
S05 ITIH5_CCL25 (DSRCT): -0.26
S16 Mast_Cell: -0.25
S04 Myeloid: -0.25
S15 Plasma: -0.25
S09 T_Cell: -0.22
DepMap
n = 1,186
DepMap Q25 = -0.45
−0.8
−0.6
−0.4
−0.2
0.0
0.2
Chronos score (more negative = stronger dependency)

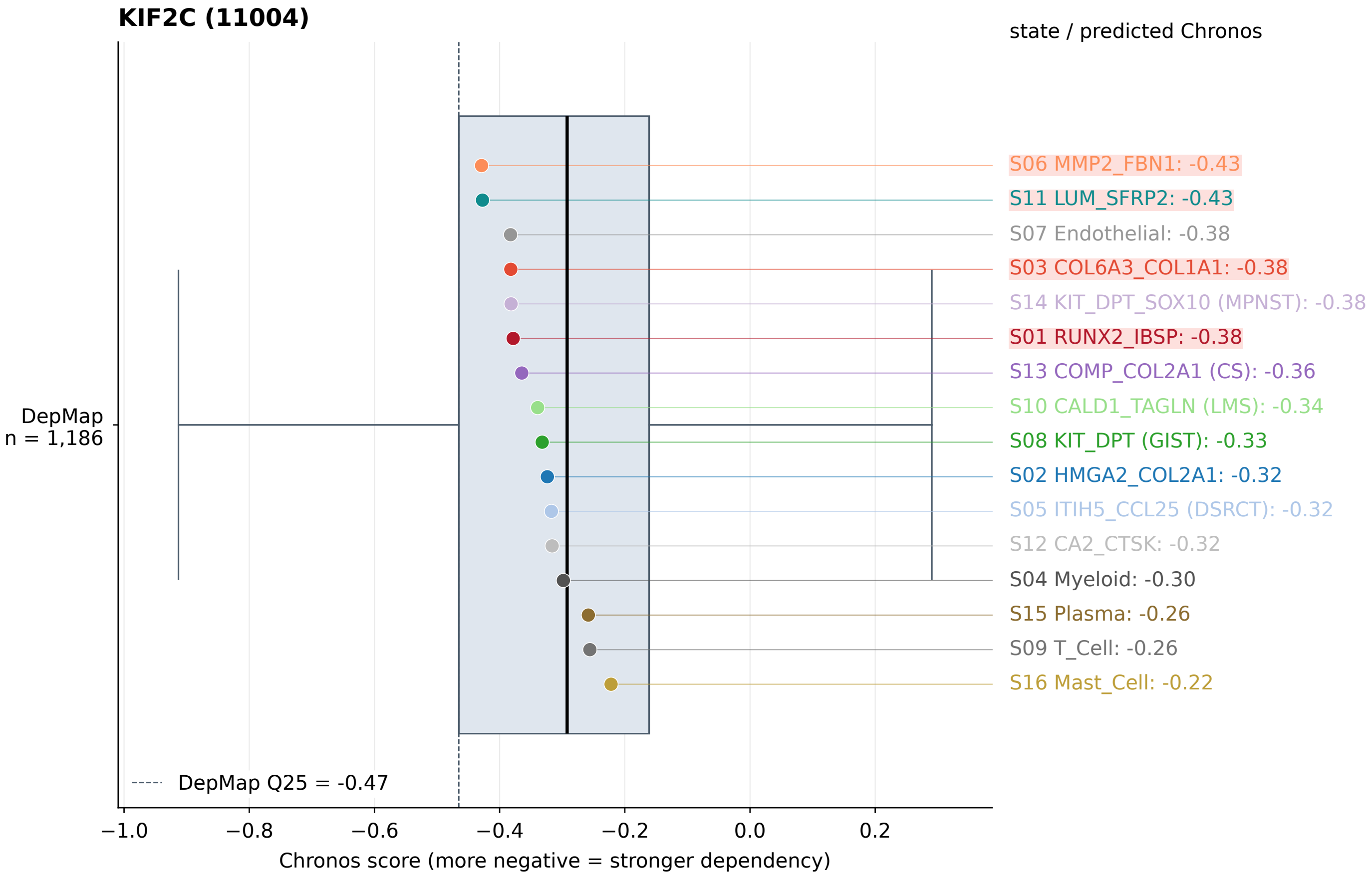

KIF2C (11004)
state / predicted Chronos
S06 MMP2_FBN1: -0.43
S11 LUM_SFRP2: -0.43
S07 Endothelial: -0.38
S03 COL6A3_COL1A1: -0.38
S14 KIT_DPT_SOX10 (MPNST): -0.38
S01 RUNX2_IBSP: -0.38
S13 COMP_COL2A1 (CS): -0.36
S10 CALD1_TAGLN (LMS): -0.34
S08 KIT_DPT (GIST): -0.33
S02 HMGA2_COL2A1: -0.32
S05 ITIH5_CCL25 (DSRCT): -0.32
S12 CA2_CTSK: -0.32
S04 Myeloid: -0.30
S15 Plasma: -0.26
S09 T_Cell: -0.26
S16 Mast_Cell: -0.22
DepMap
n = 1,186
DepMap Q25 = -0.47
−1.0 −0.8 −0.6 −0.4 −0.2 0.0 0.2
Chronos score (more negative = stronger dependency)

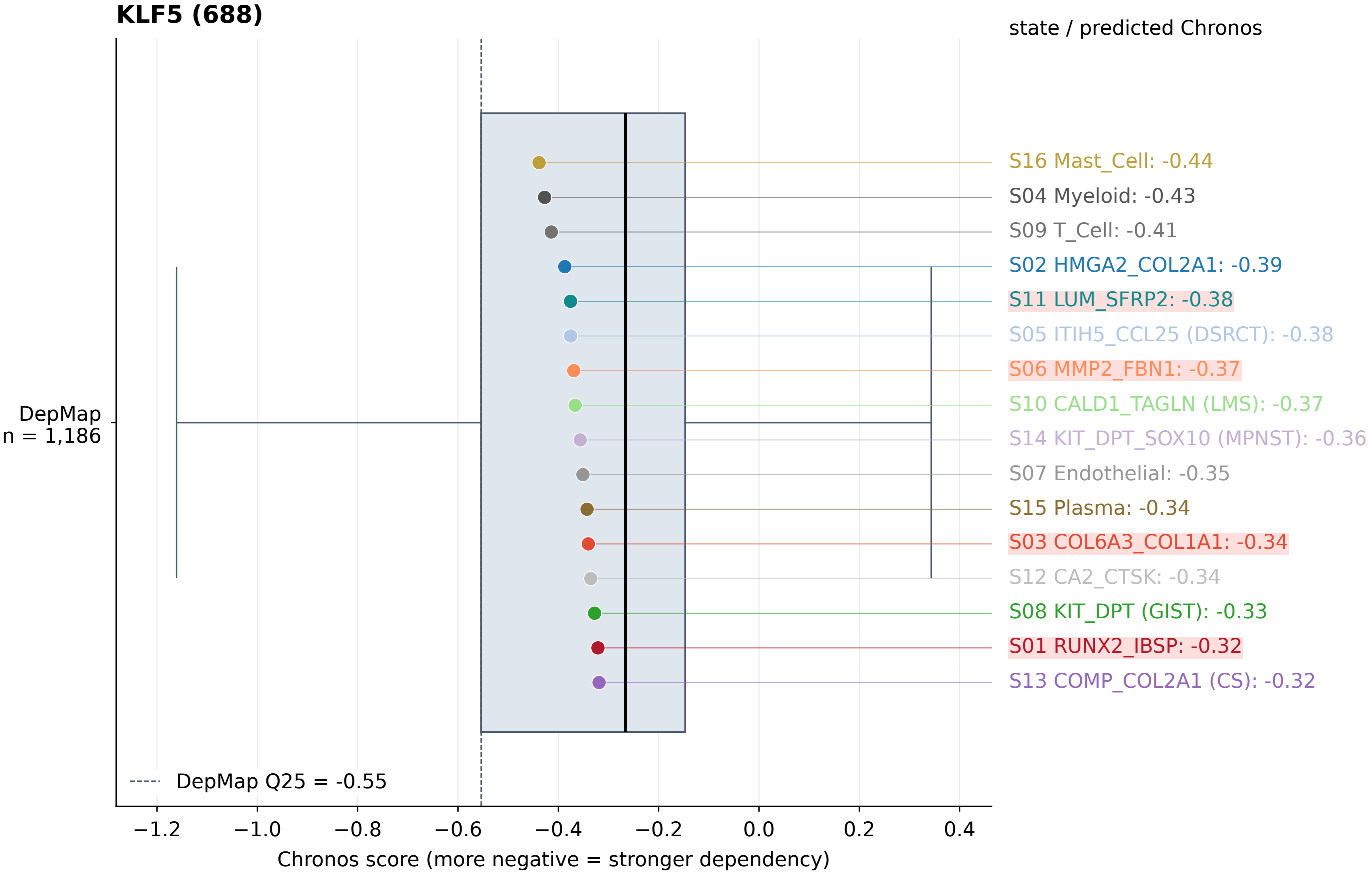

KLF5 (688)
state / predicted Chronos
S16 Mast_Cell: -0.44
S04 Myeloid: -0.43
S09 T_Cell: -0.41
S02 HMGA2_COL2A1: -0.39
S11 LUM_SFRP2: -0.38
S05 ITIH5_CCL25 (DSRCT): -0.38
S06 MMP2_FBN1: -0.37
S10 CALD1_TAGLN (LMS): -0.37
S14 KIT_DPT_SOX10 (MPNST): -0.36
S07 Endothelial: -0.35
S15 Plasma: -0.34
S03 COL6A3_COL1A1: -0.34
S12 CA2_CTSK: -0.34
S08 KIT_DPT (GIST): -0.33
S01 RUNX2_IBSP: -0.32
S13 COMP_COL2A1 (CS): -0.32
DepMap
n = 1,186
DepMap Q25 = -0.55
−1.2 −1.0 −0.8 −0.6 −0.4 −0.2 0.0 0.2 0.4
Chronos score (more negative = stronger dependency)

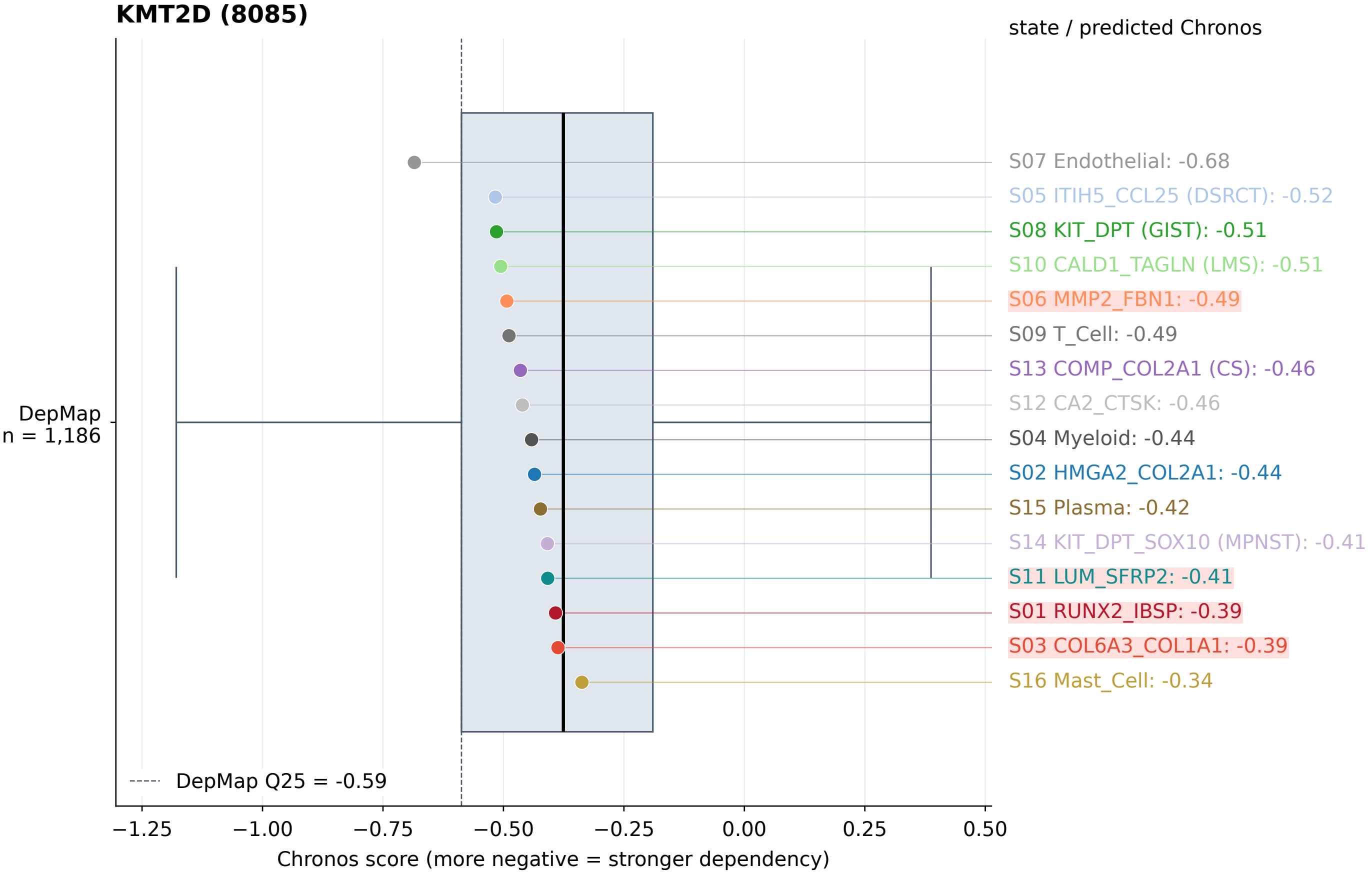

KMT2D (8085)
state / predicted Chronos
S07 Endothelial: -0.68
S05 ITIH5_CCL25 (DSRCT): -0.52
S08 KIT_DPT (GIST): -0.51
S10 CALD1_TAGLN (LMS): -0.51
S06 MMP2_FBN1: -0.49
S09 T_Cell: -0.49
S13 COMP_COL2A1 (CS): -0.46
S12 CA2_CTSK: -0.46
S04 Myeloid: -0.44
S02 HMGA2_COL2A1: -0.44
S15 Plasma: -0.42
S14 KIT_DPT_SOX10 (MPNST): -0.41
S11 LUM_SFRP2: -0.41
S01 RUNX2_IBSP: -0.39
S03 COL6A3_COL1A1: -0.39
S16 Mast_Cell: -0.34
DepMap
n = 1,186
DepMap Q25 = -0.59
−1.25 −1.00 −0.75 −0.50 −0.25 0.00 0.25 0.50
Chronos score (more negative = stronger dependency)

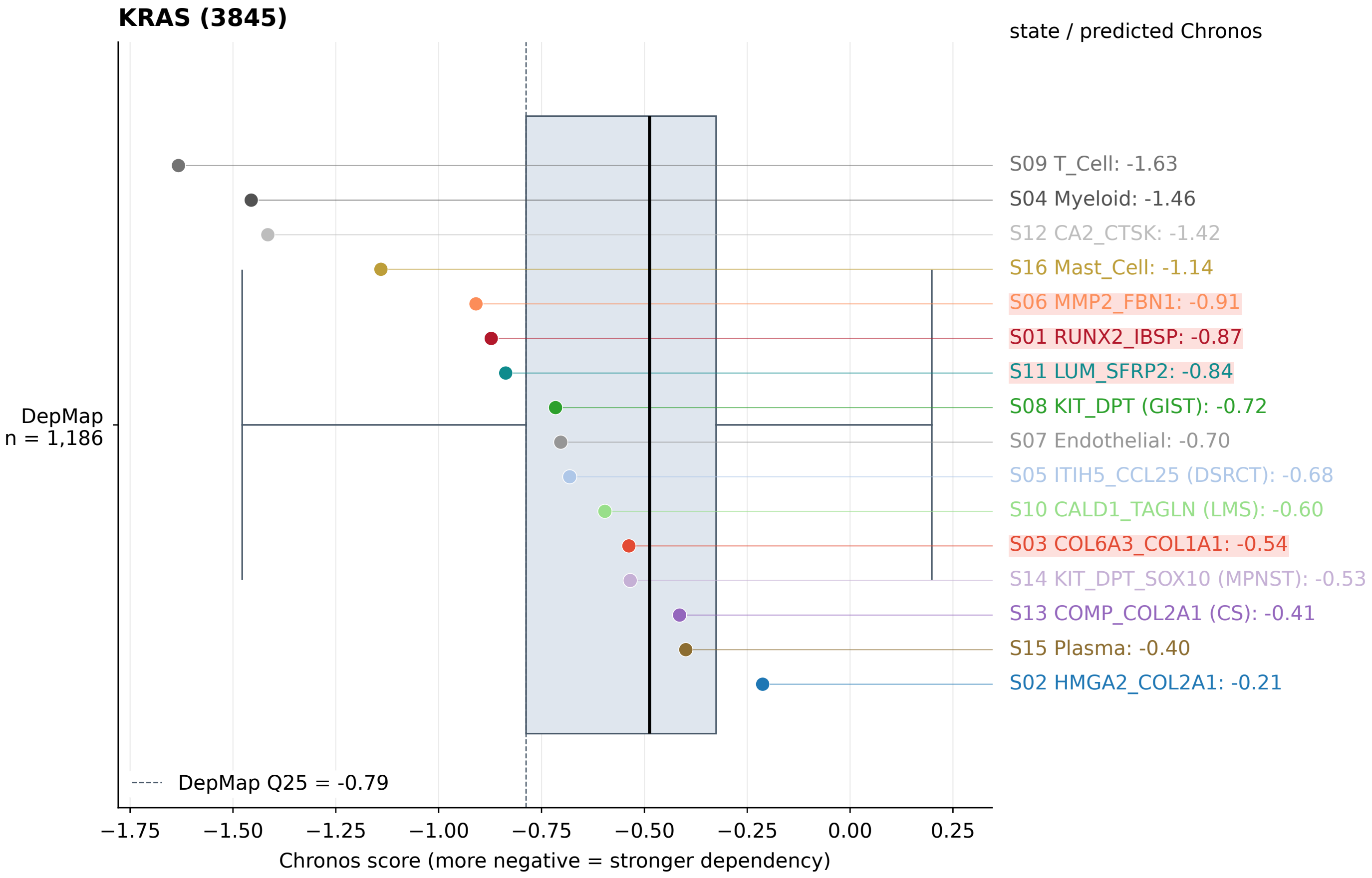

KRAS (3845)
state / predicted Chronos
S09 T_Cell: -1.63
S04 Myeloid: -1.46
S12 CA2_CTSK: -1.42
S16 Mast_Cell: -1.14
S06 MMP2_FBN1: -0.91
S01 RUNX2_IBSP: -0.87
S11 LUM_SFRP2: -0.84
S08 KIT_DPT (GIST): -0.72
S07 Endothelial: -0.70
S05 ITIH5_CCL25 (DSRCT): -0.68
S10 CALD1_TAGLN (LMS): -0.60
S03 COL6A3_COL1A1: -0.54
S14 KIT_DPT_SOX10 (MPNST): -0.53
S13 COMP_COL2A1 (CS): -0.41
S15 Plasma: -0.40
S02 HMGA2_COL2A1: -0.21
DepMap
n = 1,186
DepMap Q25 = -0.79
−1.75 −1.50 −1.25 −1.00 −0.75 −0.50 −0.25 0.00 0.25
Chronos score (more negative = stronger dependency)

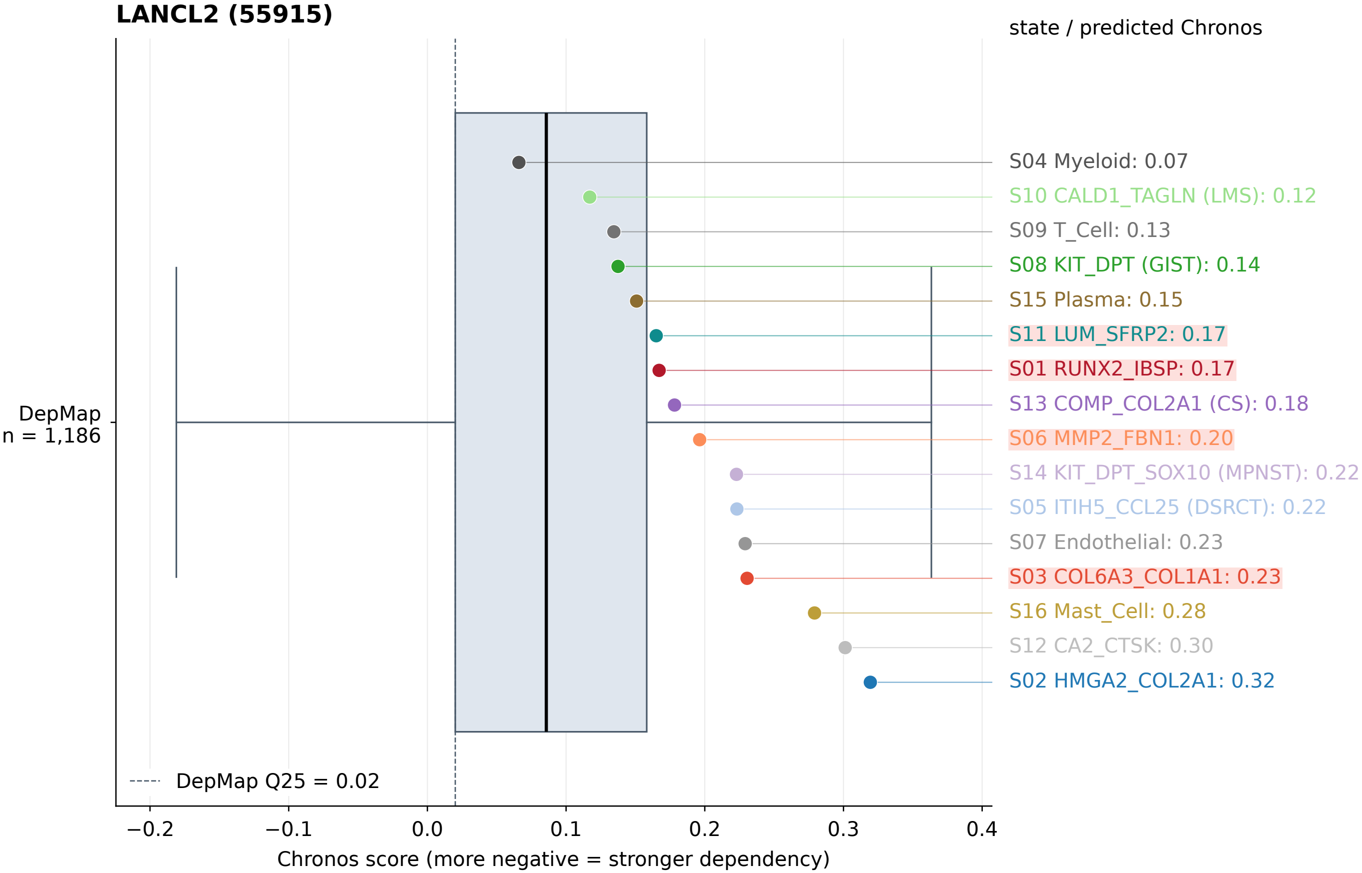

LANCL2 (55915)
state / predicted Chronos
S04 Myeloid: 0.07
S10 CALD1_TAGLN (LMS): 0.12
S09 T_Cell: 0.13
S08 KIT_DPT (GIST): 0.14
S15 Plasma: 0.15
S11 LUM_SFRP2: 0.17
S01 RUNX2_IBSP: 0.17
S13 COMP_COL2A1 (CS): 0.18
S06 MMP2_FBN1: 0.20
S14 KIT_DPT_SOX10 (MPNST): 0.22
S05 ITIH5_CCL25 (DSRCT): 0.22
S07 Endothelial: 0.23
S03 COL6A3_COL1A1: 0.23
S16 Mast_Cell: 0.28
S12 CA2_CTSK: 0.30
S02 HMGA2_COL2A1: 0.32
DepMap
n = 1,186
DepMap Q25 = 0.02
−0.2
−0.1
0.0
0.1
0.2
0.3
0.4
Chronos score (more negative = stronger dependency)

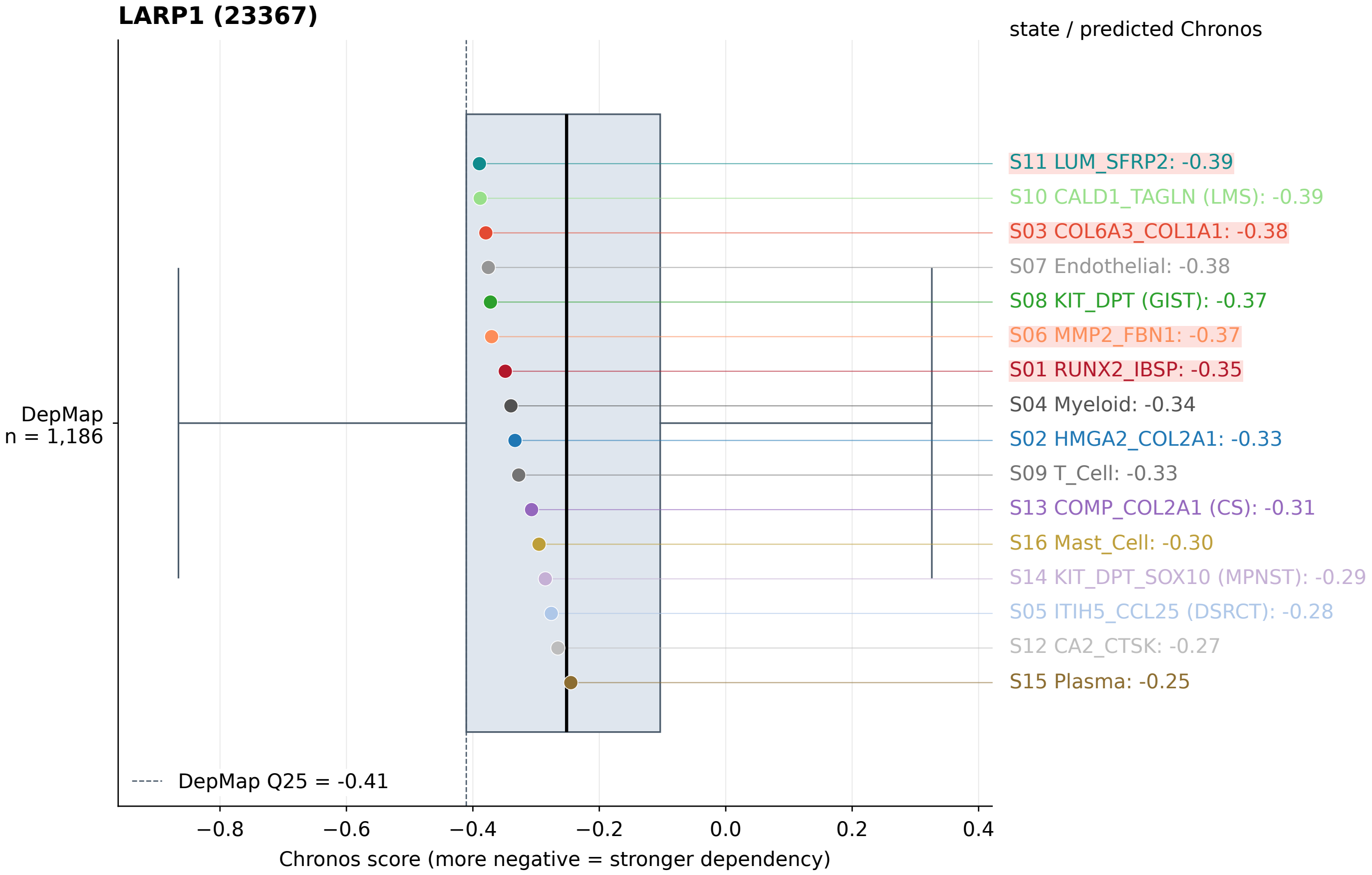

LARP1 (23367)
state / predicted Chronos
S11 LUM_SFRP2: -0.39
S10 CALD1_TAGLN (LMS): -0.39
S03 COL6A3_COL1A1: -0.38
S07 Endothelial: -0.38
S08 KIT_DPT (GIST): -0.37
S06 MMP2_FBN1: -0.37
S01 RUNX2_IBSP: -0.35
S04 Myeloid: -0.34
S02 HMGA2_COL2A1: -0.33
S09 T_Cell: -0.33
S13 COMP_COL2A1 (CS): -0.31
S16 Mast_Cell: -0.30
S14 KIT_DPT_SOX10 (MPNST): -0.29
S05 ITIH5_CCL25 (DSRCT): -0.28
S12 CA2_CTSK: -0.27
S15 Plasma: -0.25
DepMap
n = 1,186
DepMap Q25 = -0.41
−0.8 −0.6 −0.4 −0.2 0.0 0.2 0.4
Chronos score (more negative = stronger dependency)

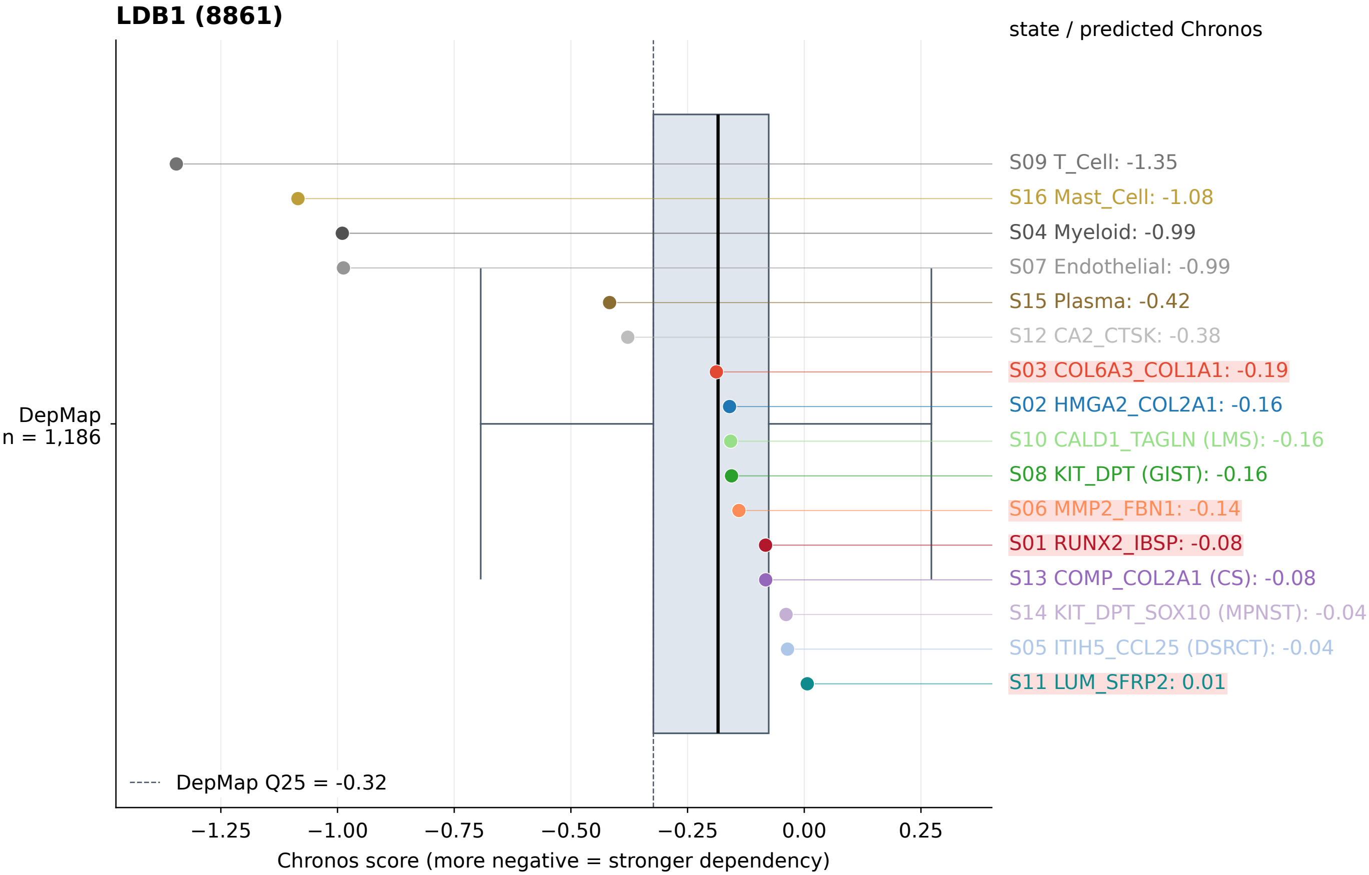

LDB1 (8861)
state / predicted Chronos
S09 T_Cell: -1.35
S16 Mast_Cell: -1.08
S04 Myeloid: -0.99
S07 Endothelial: -0.99
S15 Plasma: -0.42
S12 CA2_CTSK: -0.38
S03 COL6A3_COL1A1: -0.19
S02 HMGA2_COL2A1: -0.16
S10 CALD1_TAGLN (LMS): -0.16
S08 KIT_DPT (GIST): -0.16
S06 MMP2_FBN1: -0.14
S01 RUNX2_IBSP: -0.08
S13 COMP_COL2A1 (CS): -0.08
S14 KIT_DPT_SOX10 (MPNST): -0.04
S05 ITIH5_CCL25 (DSRCT): -0.04
S11 LUM_SFRP2: 0.01
DepMap
n = 1,186
DepMap Q25 = -0.32
−1.25
−1.00
−0.75
−0.50
−0.25
0.00
0.25
Chronos score (more negative = stronger dependency)

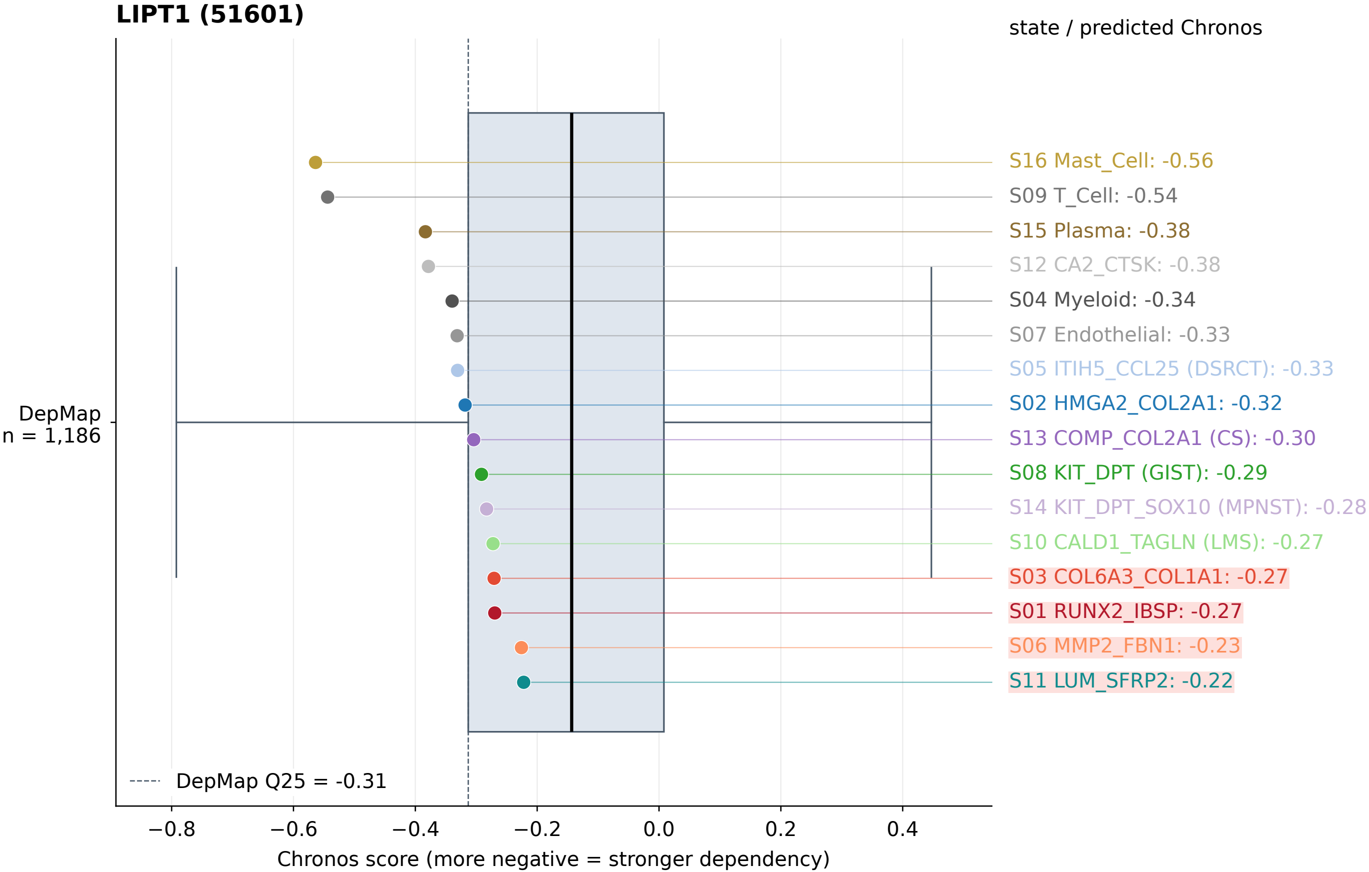

LIPT1 (51601)
state / predicted Chronos
S16 Mast_Cell: -0.56
S09 T_Cell: -0.54
S15 Plasma: -0.38
S12 CA2_CTSK: -0.38
S04 Myeloid: -0.34
S07 Endothelial: -0.33
S05 ITIH5_CCL25 (DSRCT): -0.33
S02 HMGA2_COL2A1: -0.32
S13 COMP_COL2A1 (CS): -0.30
S08 KIT_DPT (GIST): -0.29
S14 KIT_DPT_SOX10 (MPNST): -0.28
S10 CALD1_TAGLN (LMS): -0.27
S03 COL6A3_COL1A1: -0.27
S01 RUNX2_IBSP: -0.27
S06 MMP2_FBN1: -0.23
S11 LUM_SFRP2: -0.22
DepMap
n = 1,186
DepMap Q25 = -0.31
−0.8 −0.6 −0.4 −0.2 0.0 0.2 0.4
Chronos score (more negative = stronger dependency)

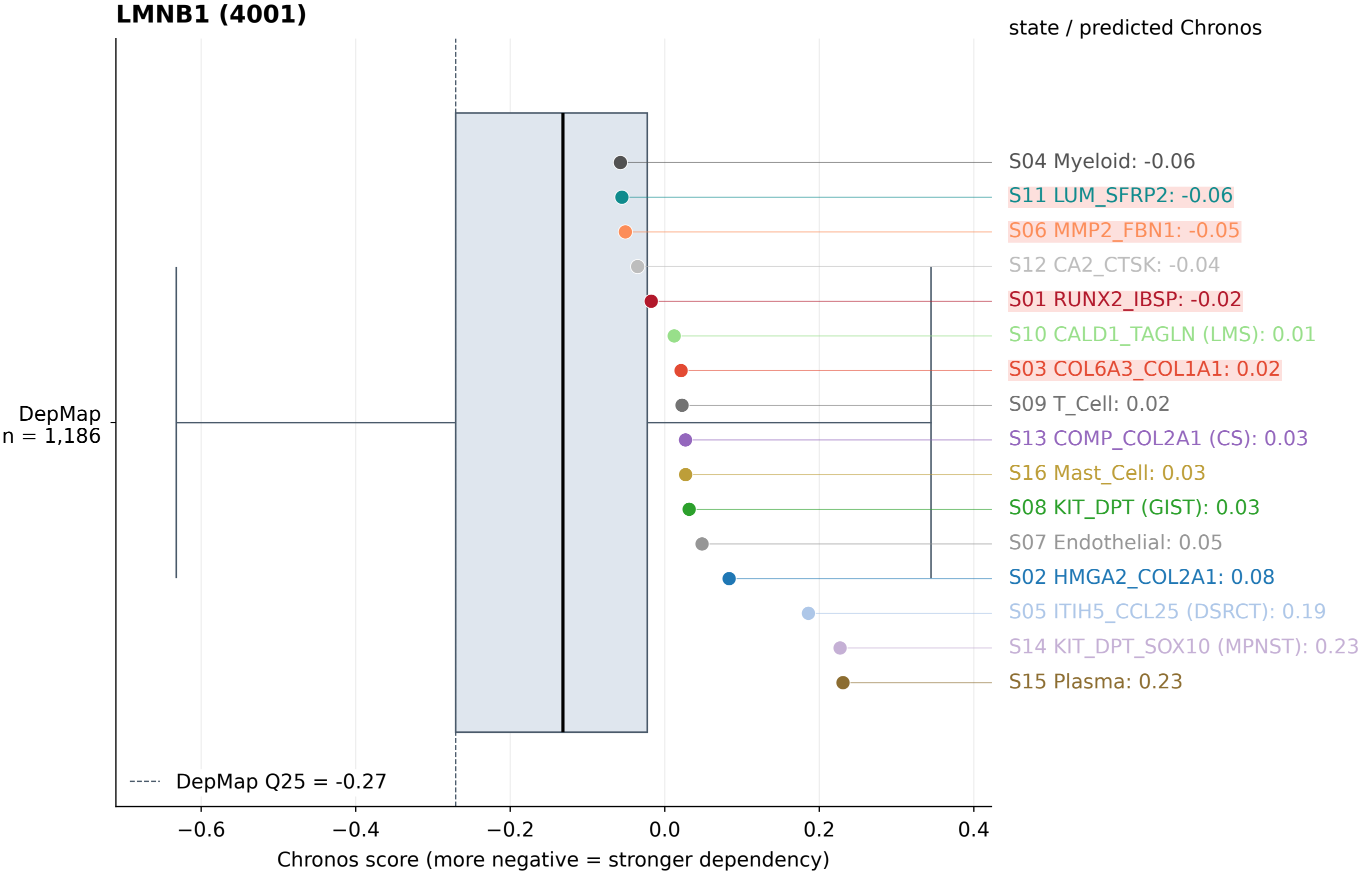

LMNB1 (4001)
state / predicted Chronos
S04 Myeloid: -0.06
S11 LUM_SFRP2: -0.06
S06 MMP2_FBN1: -0.05
S12 CA2_CTSK: -0.04
S01 RUNX2_IBSP: -0.02
S10 CALD1_TAGLN (LMS): 0.01
S03 COL6A3_COL1A1: 0.02
S09 T_Cell: 0.02
S13 COMP_COL2A1 (CS): 0.03
S16 Mast_Cell: 0.03
S08 KIT_DPT (GIST): 0.03
S07 Endothelial: 0.05
S02 HMGA2_COL2A1: 0.08
S05 ITIH5_CCL25 (DSRCT): 0.19
S14 KIT_DPT_SOX10 (MPNST): 0.23
S15 Plasma: 0.23
DepMap
n = 1,186
DepMap Q25 = -0.27
−0.6 −0.4 −0.2 0.0 0.2 0.4
Chronos score (more negative = stronger dependency)

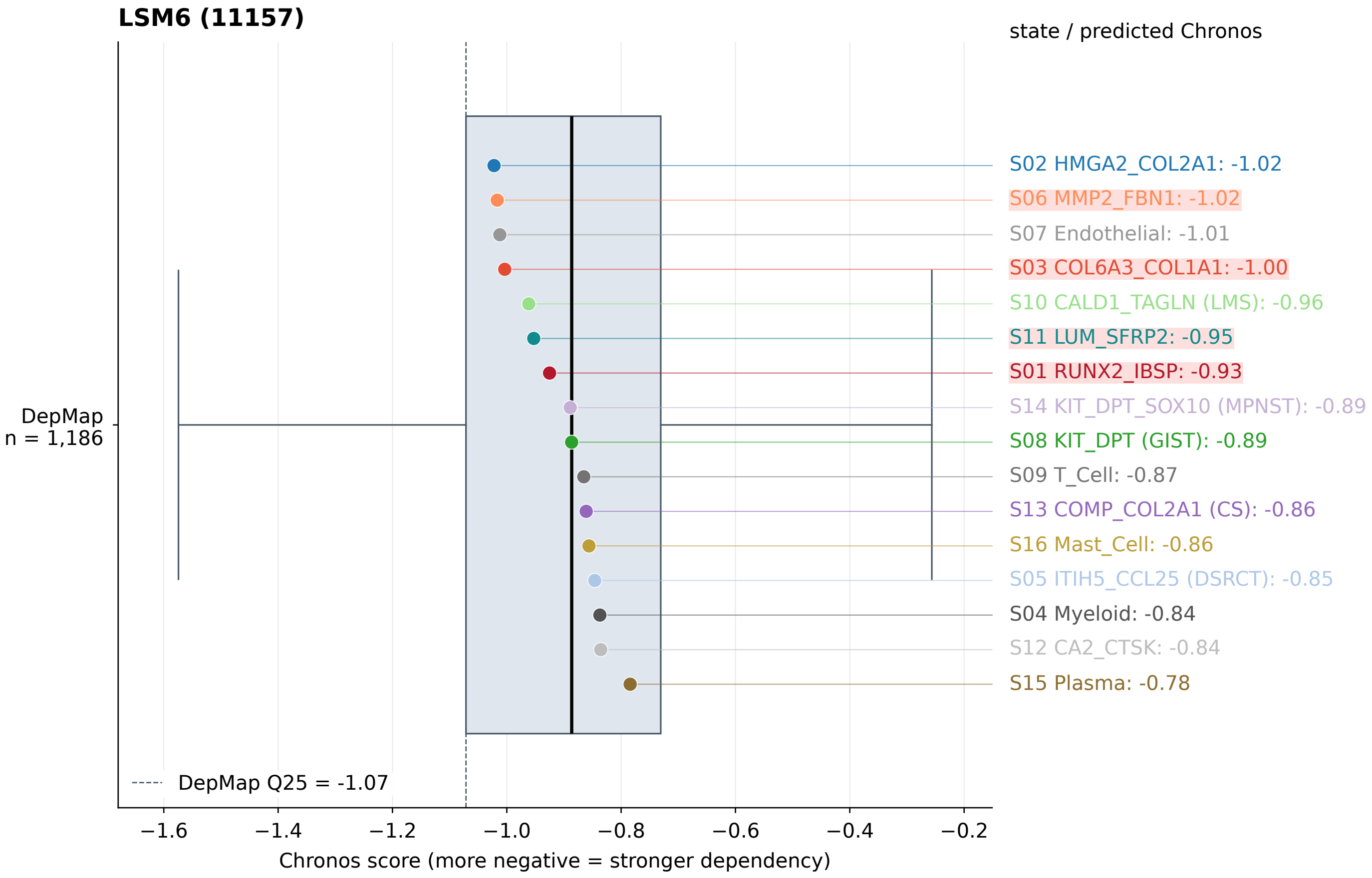

LSM6 (11157)
state / predicted Chronos
S02 HMGA2_COL2A1: -1.02
S06 MMP2_FBN1: -1.02
S07 Endothelial: -1.01
S03 COL6A3_COL1A1: -1.00
S10 CALD1_TAGLN (LMS): -0.96
S11 LUM_SFRP2: -0.95
S01 RUNX2_IBSP: -0.93
S14 KIT_DPT_SOX10 (MPNST): -0.89
S08 KIT_DPT (GIST): -0.89
S09 T_Cell: -0.87
S13 COMP_COL2A1 (CS): -0.86
S16 Mast_Cell: -0.86
S05 ITIH5_CCL25 (DSRCT): -0.85
S04 Myeloid: -0.84
S12 CA2_CTSK: -0.84
S15 Plasma: -0.78
DepMap
n = 1,186
DepMap Q25 = -1.07
−1.6 −1.4 −1.2 −1.0 −0.8 −0.6 −0.4 −0.2
Chronos score (more negative = stronger dependency)

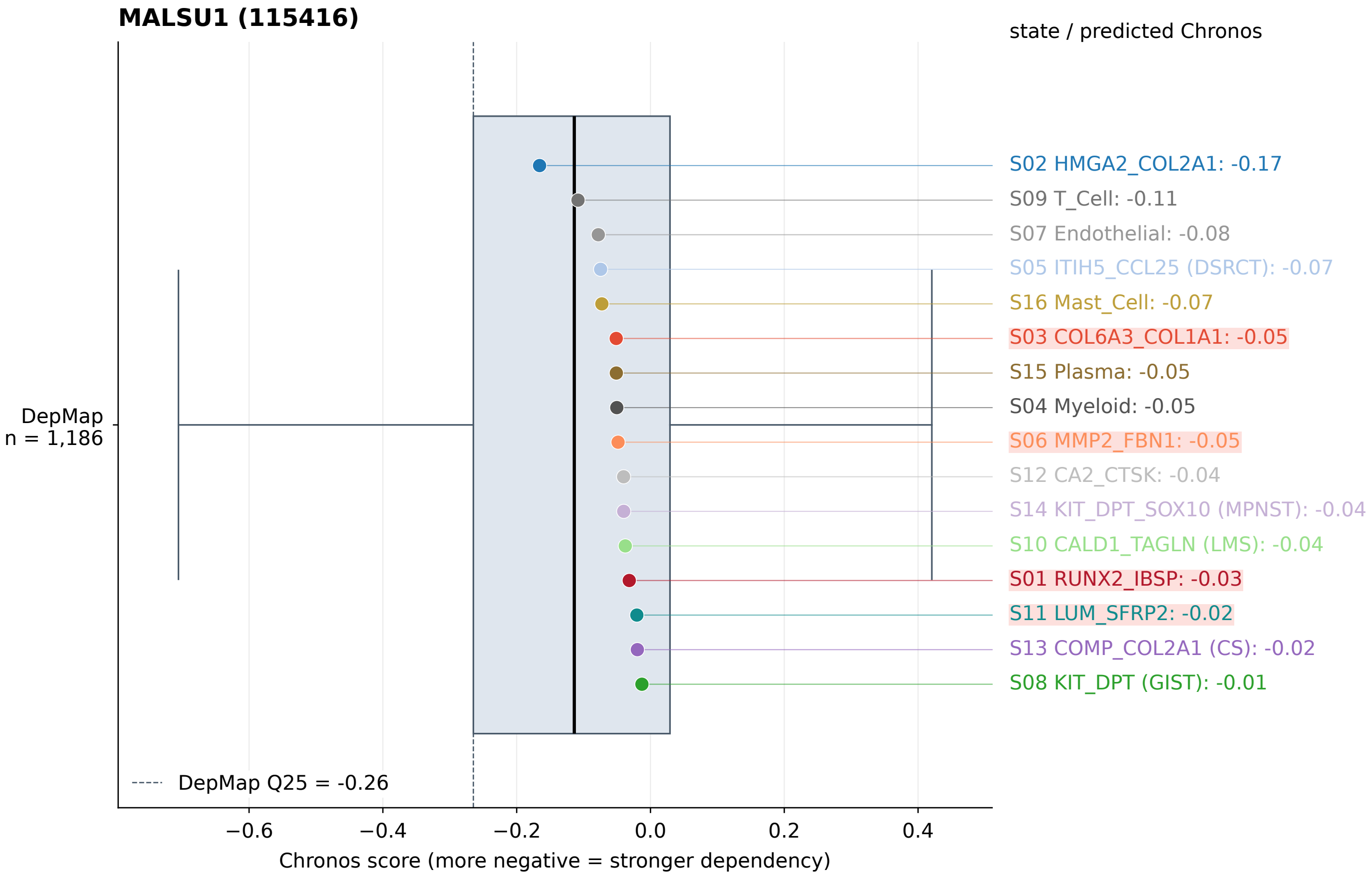

MALSU1 (115416)
state / predicted Chronos
S02 HMGA2_COL2A1: -0.17
S09 T_Cell: -0.11
S07 Endothelial: -0.08
S05 ITIH5_CCL25 (DSRCT): -0.07
S16 Mast_Cell: -0.07
S03 COL6A3_COL1A1: -0.05
S15 Plasma: -0.05
S04 Myeloid: -0.05
S06 MMP2_FBN1: -0.05
S12 CA2_CTSK: -0.04
S14 KIT_DPT_SOX10 (MPNST): -0.04
S10 CALD1_TAGLN (LMS): -0.04
S01 RUNX2_IBSP: -0.03
S11 LUM_SFRP2: -0.02
S13 COMP_COL2A1 (CS): -0.02
S08 KIT_DPT (GIST): -0.01
DepMap
n = 1,186
DepMap Q25 = -0.26
−0.6
−0.4
−0.2
0.0
0.2
0.4
Chronos score (more negative = stronger dependency)

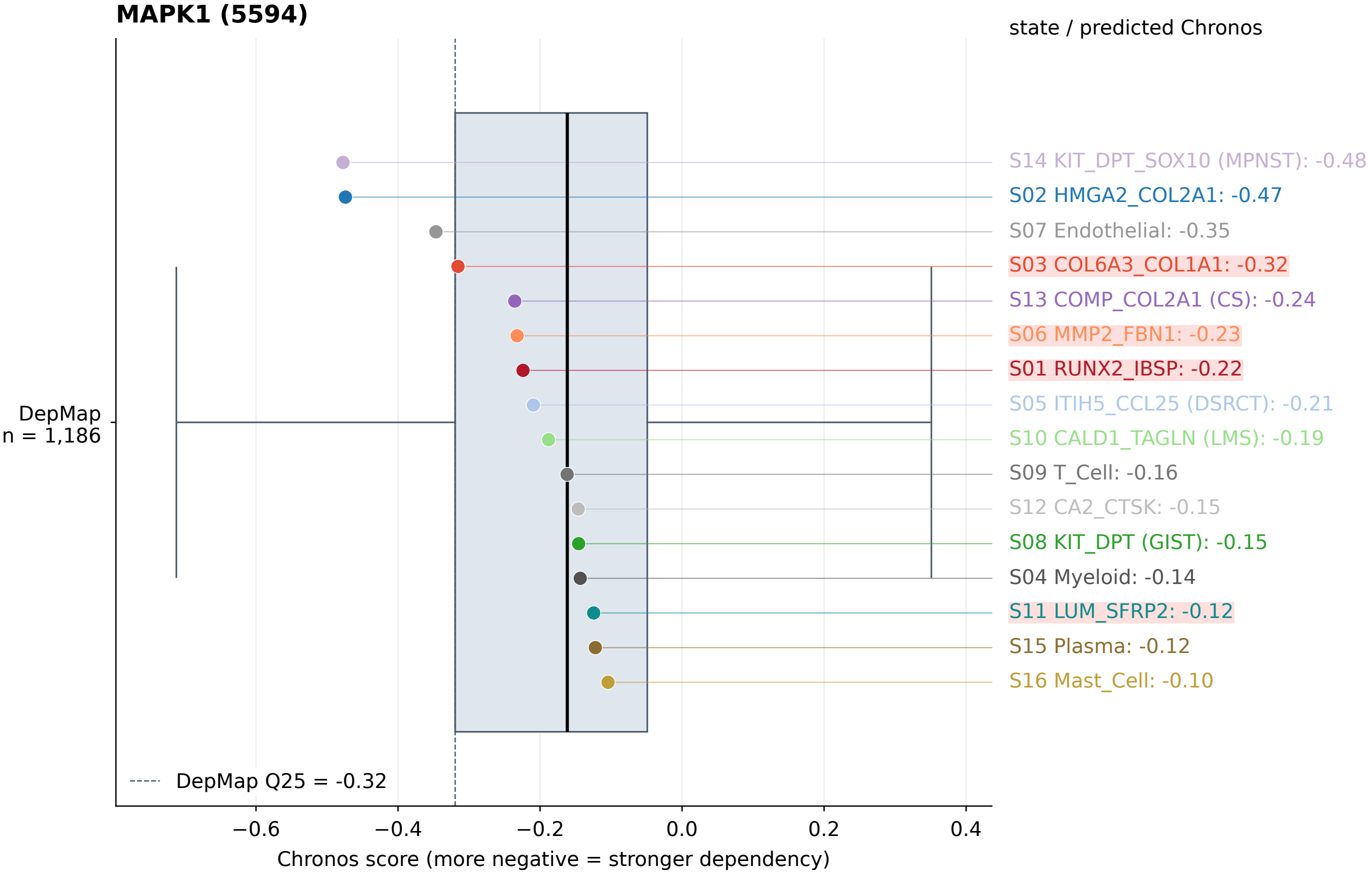

MAPK1 (5594)
state / predicted Chronos
S14 KIT_DPT_SOX10 (MPNST): -0.48
S02 HMGA2_COL2A1: -0.47
S07 Endothelial: -0.35
S03 COL6A3_COL1A1: -0.32
S13 COMP_COL2A1 (CS): -0.24
S06 MMP2_FBN1: -0.23
S01 RUNX2_IBSP: -0.22
S05 ITIH5_CCL25 (DSRCT): -0.21
S10 CALD1_TAGLN (LMS): -0.19
S09 T_Cell: -0.16
S12 CA2_CTSK: -0.15
S08 KIT_DPT (GIST): -0.15
S04 Myeloid: -0.14
S11 LUM_SFRP2: -0.12
S15 Plasma: -0.12
S16 Mast_Cell: -0.10
DepMap
n = 1,186
DepMap Q25 = -0.32
−0.6 −0.4 −0.2 0.0 0.2 0.4
Chronos score (more negative = stronger dependency)

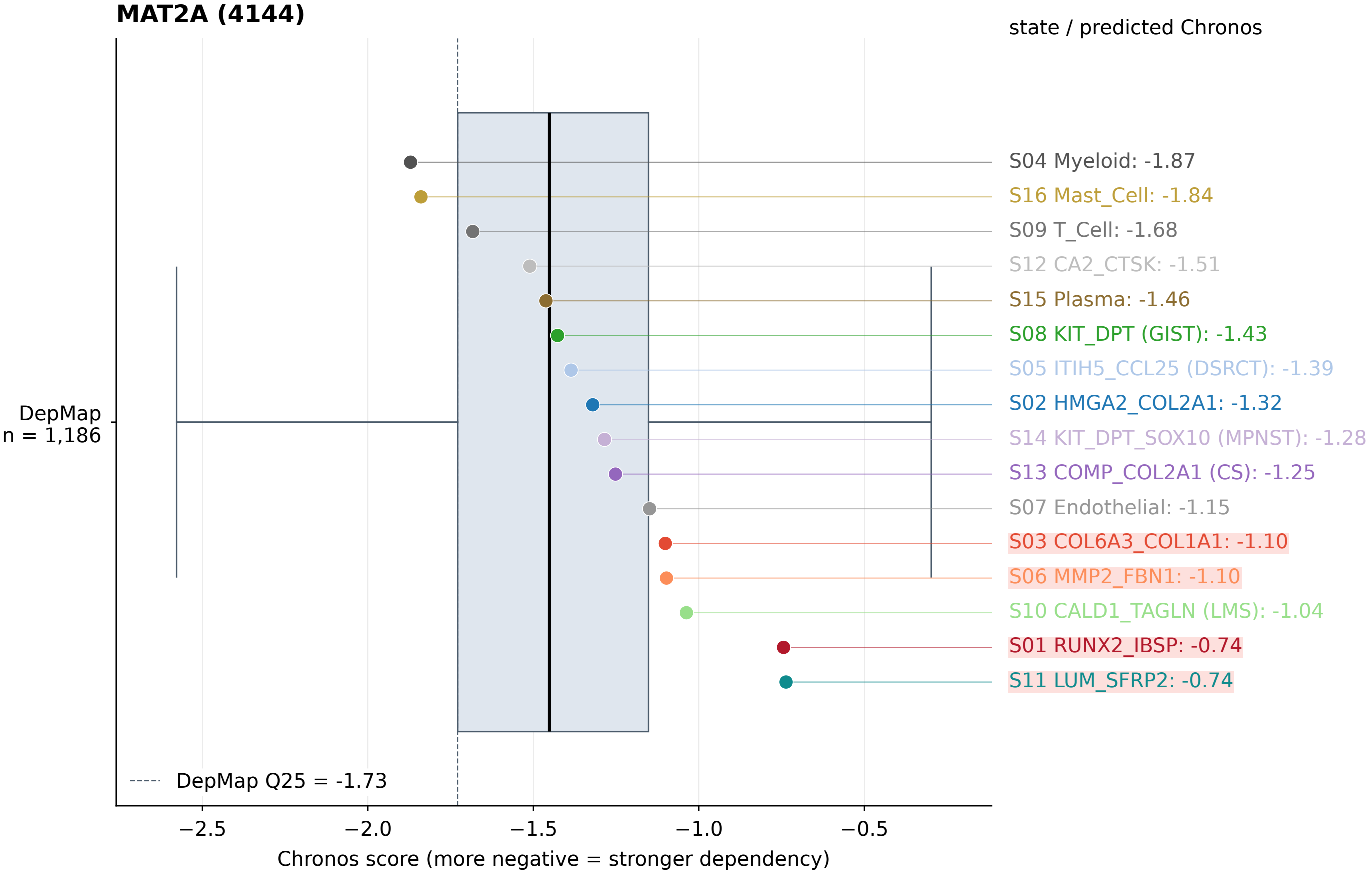

MAT2A (4144)
state / predicted Chronos
S04 Myeloid: -1.87
S16 Mast_Cell: -1.84
S09 T_Cell: -1.68
S12 CA2_CTSK: -1.51
S15 Plasma: -1.46
S08 KIT_DPT (GIST): -1.43
S05 ITIH5_CCL25 (DSRCT): -1.39
S02 HMGA2_COL2A1: -1.32
S14 KIT_DPT_SOX10 (MPNST): -1.28
S13 COMP_COL2A1 (CS): -1.25
S07 Endothelial: -1.15
S03 COL6A3_COL1A1: -1.10
S06 MMP2_FBN1: -1.10
S10 CALD1_TAGLN (LMS): -1.04
S01 RUNX2_IBSP: -0.74
S11 LUM_SFRP2: -0.74
DepMap
n = 1,186
DepMap Q25 = -1.73
−2.5 −2.0 −1.5 −1.0 −0.5
Chronos score (more negative = stronger dependency)

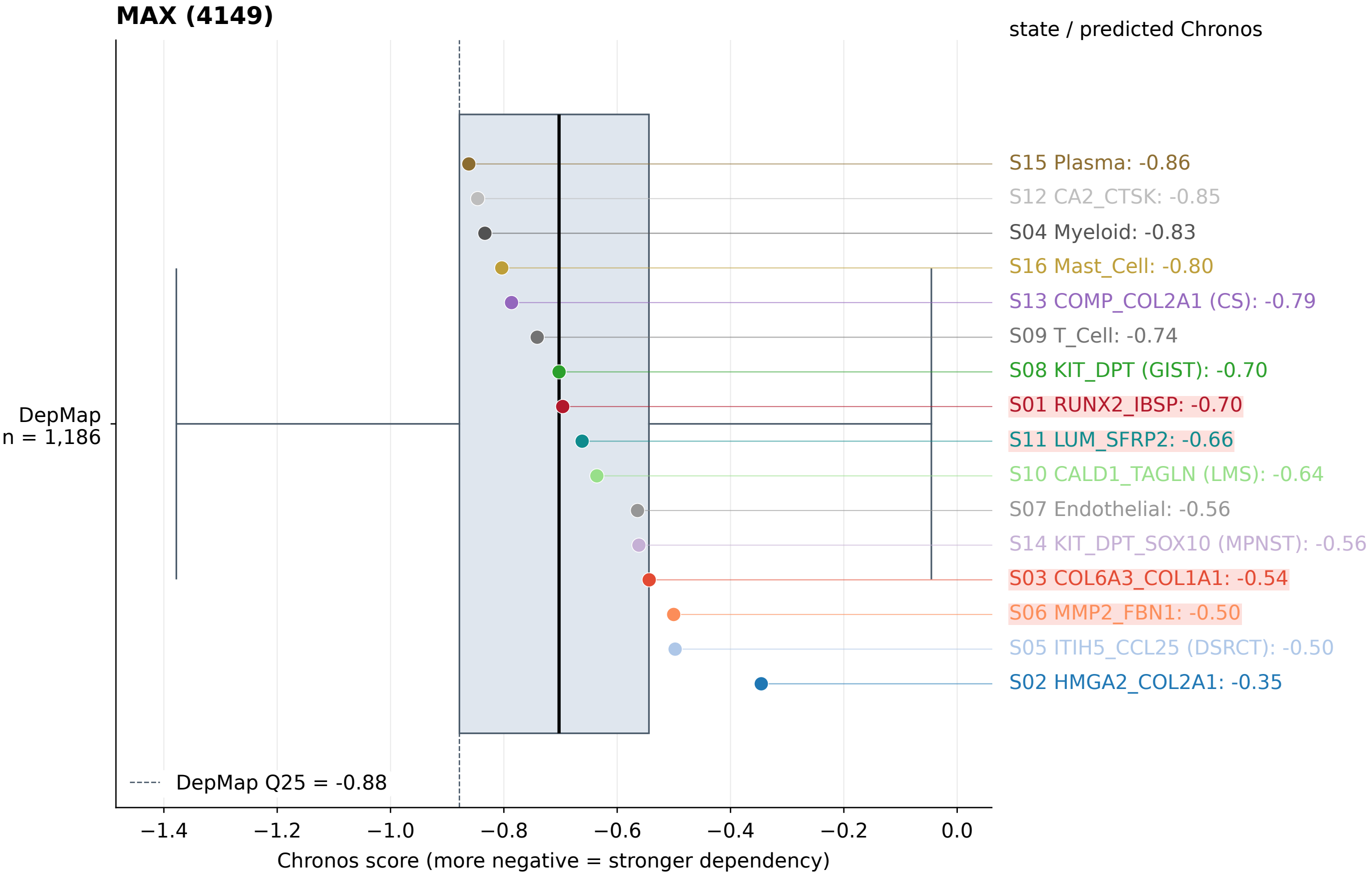

MAX (4149)
state / predicted Chronos
S15 Plasma: -0.86
S12 CA2_CTSK: -0.85
S04 Myeloid: -0.83
S16 Mast_Cell: -0.80
S13 COMP_COL2A1 (CS): -0.79
S09 T_Cell: -0.74
S08 KIT_DPT (GIST): -0.70
S01 RUNX2_IBSP: -0.70
S11 LUM_SFRP2: -0.66
S10 CALD1_TAGLN (LMS): -0.64
S07 Endothelial: -0.56
S14 KIT_DPT_SOX10 (MPNST): -0.56
S03 COL6A3_COL1A1: -0.54
S06 MMP2_FBN1: -0.50
S05 ITIH5_CCL25 (DSRCT): -0.50
S02 HMGA2_COL2A1: -0.35
DepMap
n = 1,186
DepMap Q25 = -0.88
−1.4
−1.2
−1.0
−0.8
−0.6
−0.4
−0.2
0.0
Chronos score (more negative = stronger dependency)

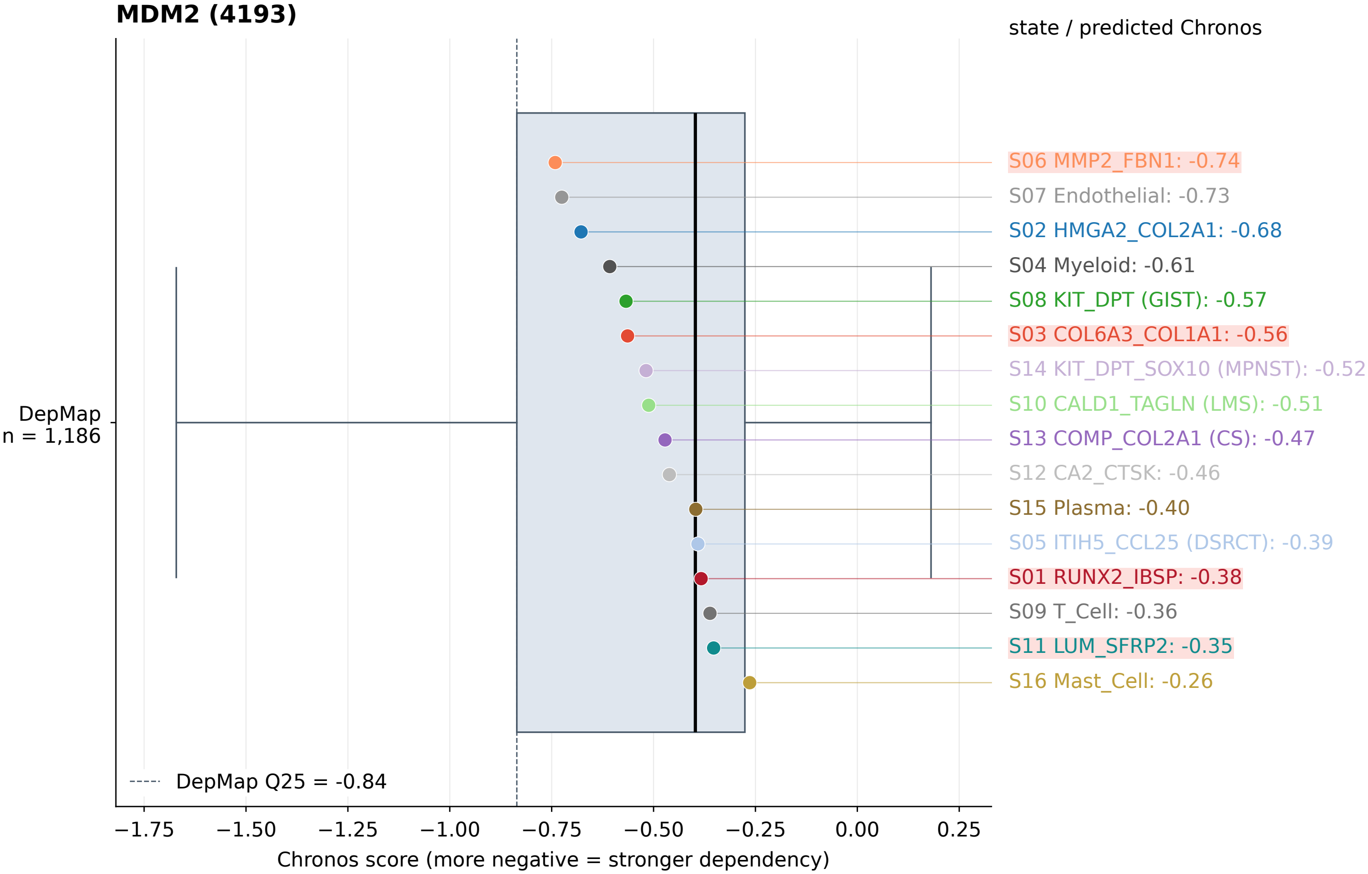

MDM2 (4193)
state / predicted Chronos
S06 MMP2_FBN1: -0.74
S07 Endothelial: -0.73
S02 HMGA2_COL2A1: -0.68
S04 Myeloid: -0.61
S08 KIT_DPT (GIST): -0.57
S03 COL6A3_COL1A1: -0.56
S14 KIT_DPT_SOX10 (MPNST): -0.52
S10 CALD1_TAGLN (LMS): -0.51
S13 COMP_COL2A1 (CS): -0.47
S12 CA2_CTSK: -0.46
S15 Plasma: -0.40
S05 ITIH5_CCL25 (DSRCT): -0.39
S01 RUNX2_IBSP: -0.38
S09 T_Cell: -0.36
S11 LUM_SFRP2: -0.35
S16 Mast_Cell: -0.26
DepMap
n = 1,186
DepMap Q25 = -0.84
−1.75 −1.50 −1.25 −1.00 −0.75 −0.50 −0.25 0.00 0.25
Chronos score (more negative = stronger dependency)

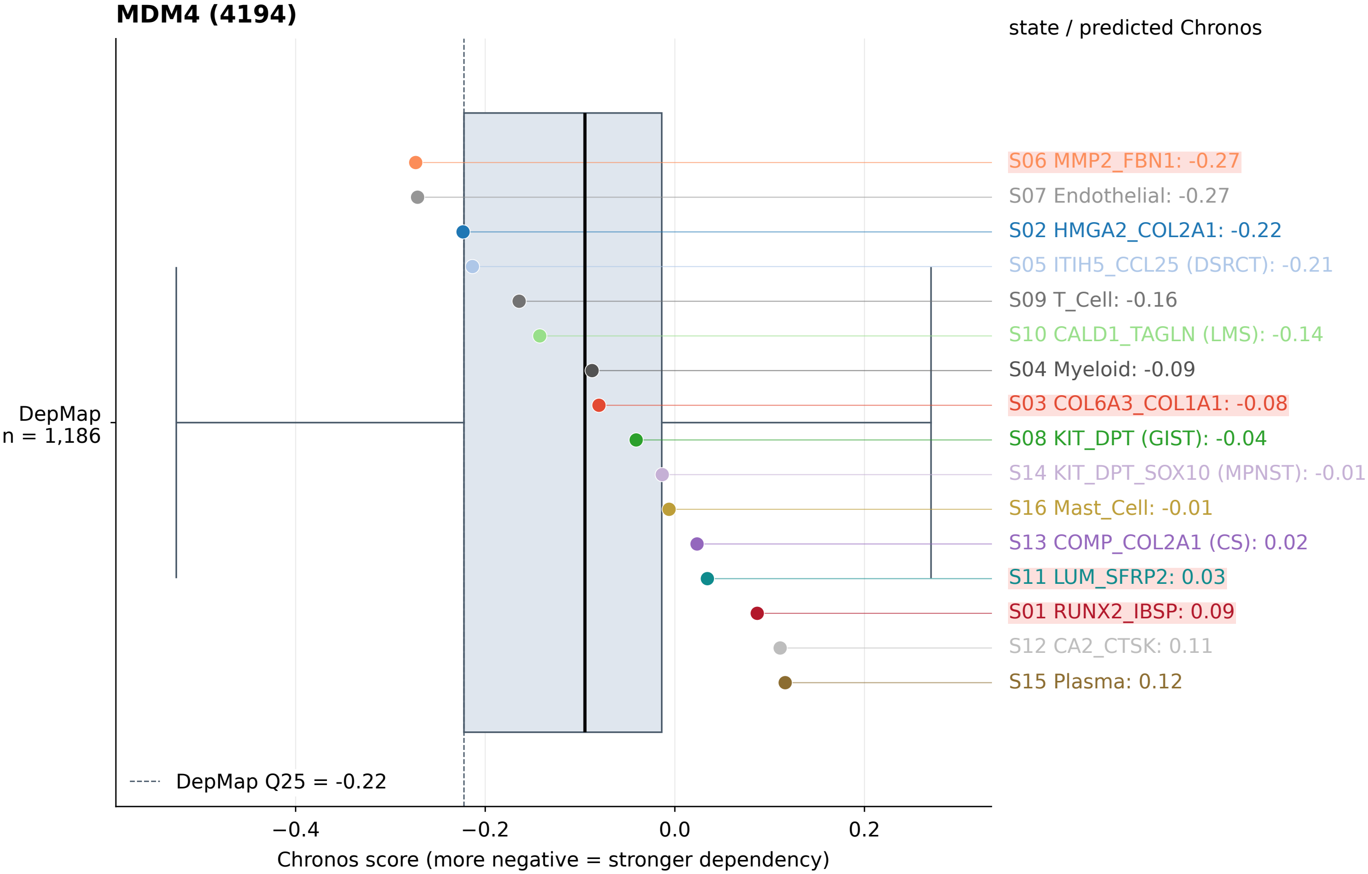

MDM4 (4194)
state / predicted Chronos
S06 MMP2_FBN1: -0.27
S07 Endothelial: -0.27
S02 HMGA2_COL2A1: -0.22
S05 ITIH5_CCL25 (DSRCT): -0.21
S09 T_Cell: -0.16
S10 CALD1_TAGLN (LMS): -0.14
S04 Myeloid: -0.09
S03 COL6A3_COL1A1: -0.08
S08 KIT_DPT (GIST): -0.04
S14 KIT_DPT_SOX10 (MPNST): -0.01
S16 Mast_Cell: -0.01
S13 COMP_COL2A1 (CS): 0.02
S11 LUM_SFRP2: 0.03
S01 RUNX2_IBSP: 0.09
S12 CA2_CTSK: 0.11
S15 Plasma: 0.12
DepMap
n = 1,186
DepMap Q25 = -0.22
−0.4
−0.2
0.0
0.2
Chronos score (more negative = stronger dependency)

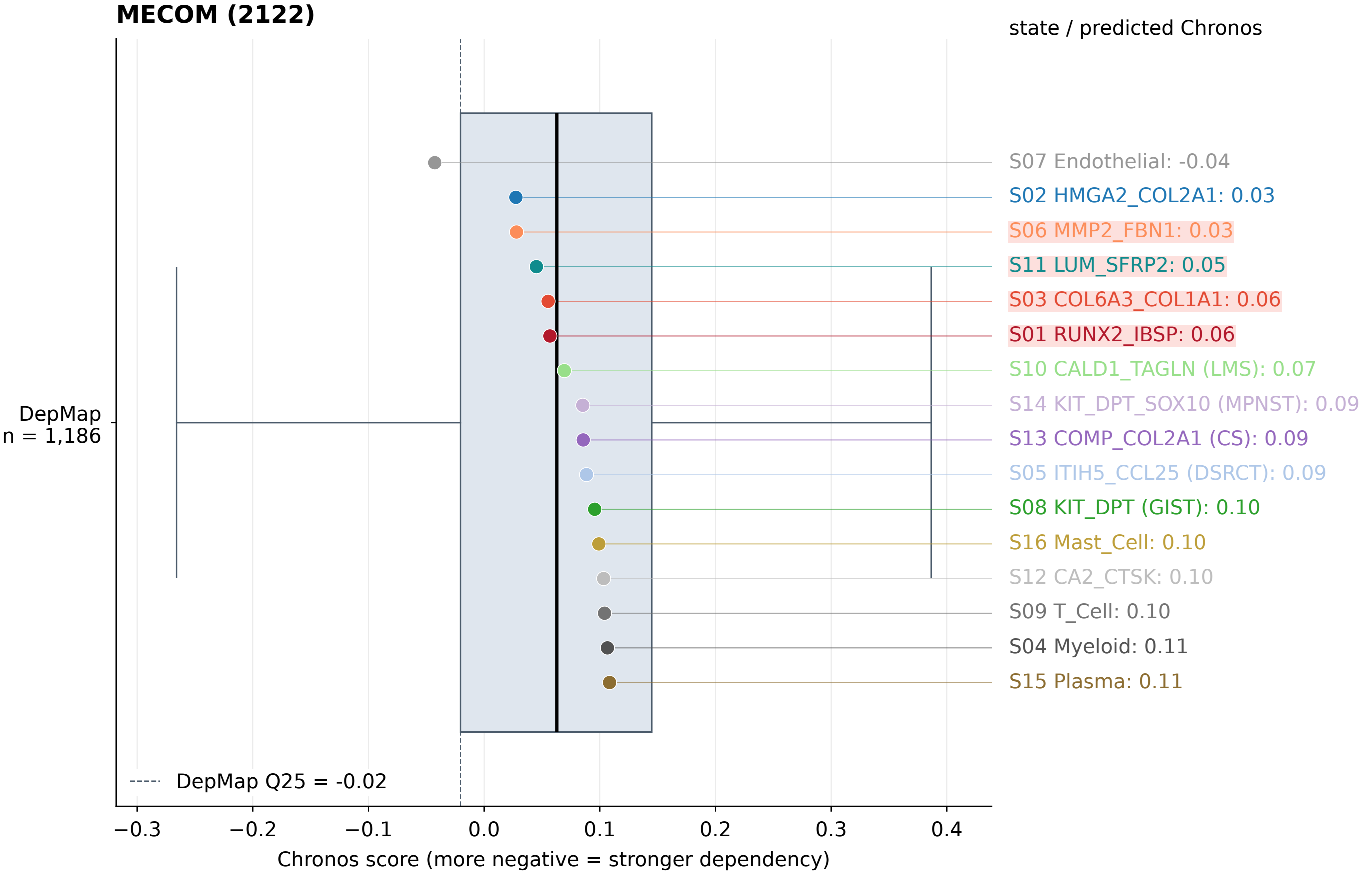

MECOM (2122)
state / predicted Chronos
S07 Endothelial: -0.04
S02 HMGA2_COL2A1: 0.03
S06 MMP2_FBN1: 0.03
S11 LUM_SFRP2: 0.05
S03 COL6A3_COL1A1: 0.06
S01 RUNX2_IBSP: 0.06
S10 CALD1_TAGLN (LMS): 0.07
S14 KIT_DPT_SOX10 (MPNST): 0.09
S13 COMP_COL2A1 (CS): 0.09
S05 ITIH5_CCL25 (DSRCT): 0.09
S08 KIT_DPT (GIST): 0.10
S16 Mast_Cell: 0.10
S12 CA2_CTSK: 0.10
S09 T_Cell: 0.10
S04 Myeloid: 0.11
S15 Plasma: 0.11
DepMap
n = 1,186
DepMap Q25 = -0.02
−0.3
−0.2
−0.1
0.0
0.1
0.2
0.3
0.4
Chronos score (more negative = stronger dependency)

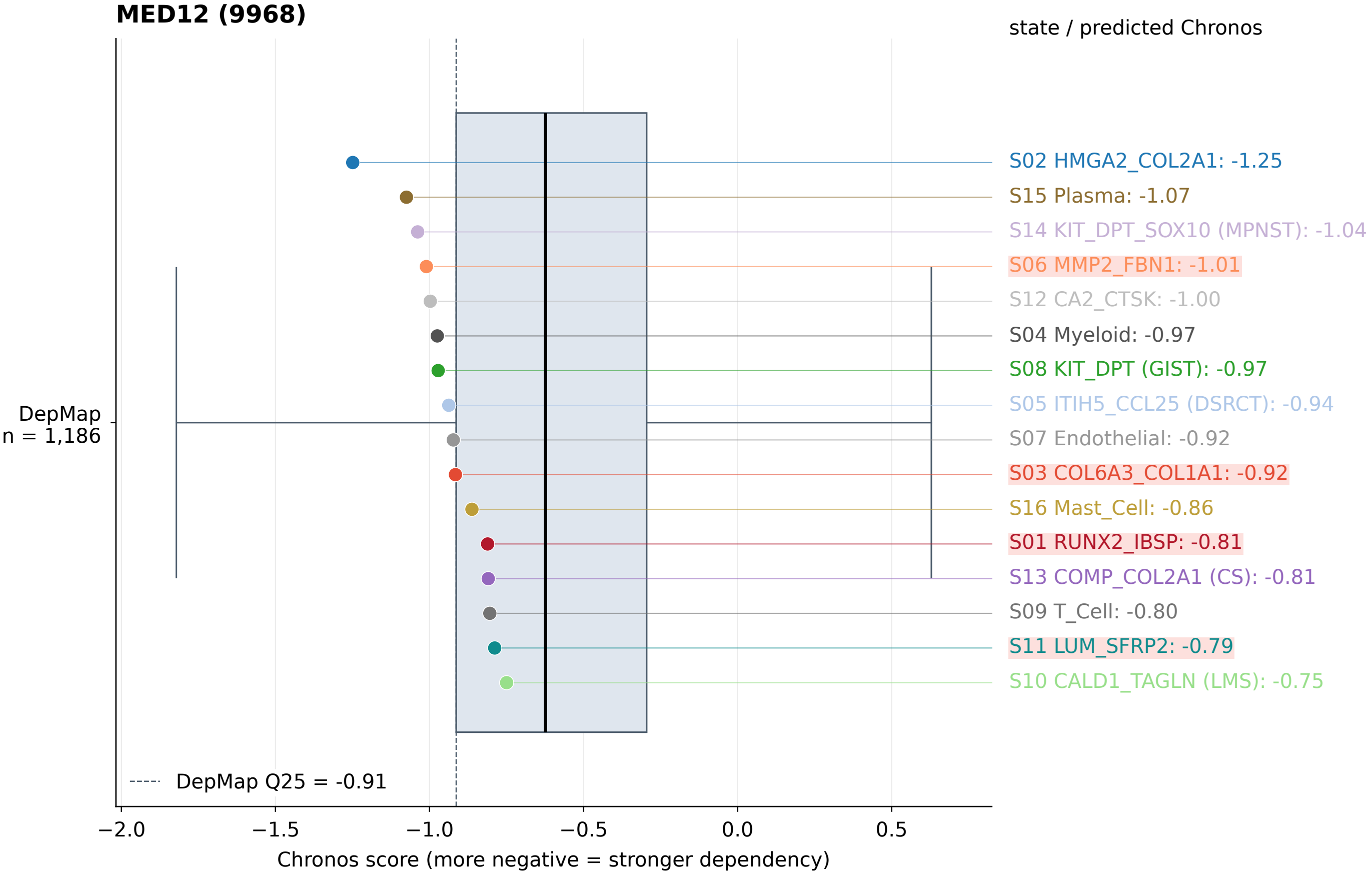

MED12 (9968)
state / predicted Chronos
S02 HMGA2_COL2A1: -1.25
S15 Plasma: -1.07
S14 KIT_DPT_SOX10 (MPNST): -1.04
S06 MMP2_FBN1: -1.01
S12 CA2_CTSK: -1.00
S04 Myeloid: -0.97
S08 KIT_DPT (GIST): -0.97
S05 ITIH5_CCL25 (DSRCT): -0.94
S07 Endothelial: -0.92
S03 COL6A3_COL1A1: -0.92
S16 Mast_Cell: -0.86
S01 RUNX2_IBSP: -0.81
S13 COMP_COL2A1 (CS): -0.81
S09 T_Cell: -0.80
S11 LUM_SFRP2: -0.79
S10 CALD1_TAGLN (LMS): -0.75
DepMap
n = 1,186
DepMap Q25 = -0.91
−2.0
−1.5
−1.0
−0.5
0.0
0.5
Chronos score (more negative = stronger dependency)

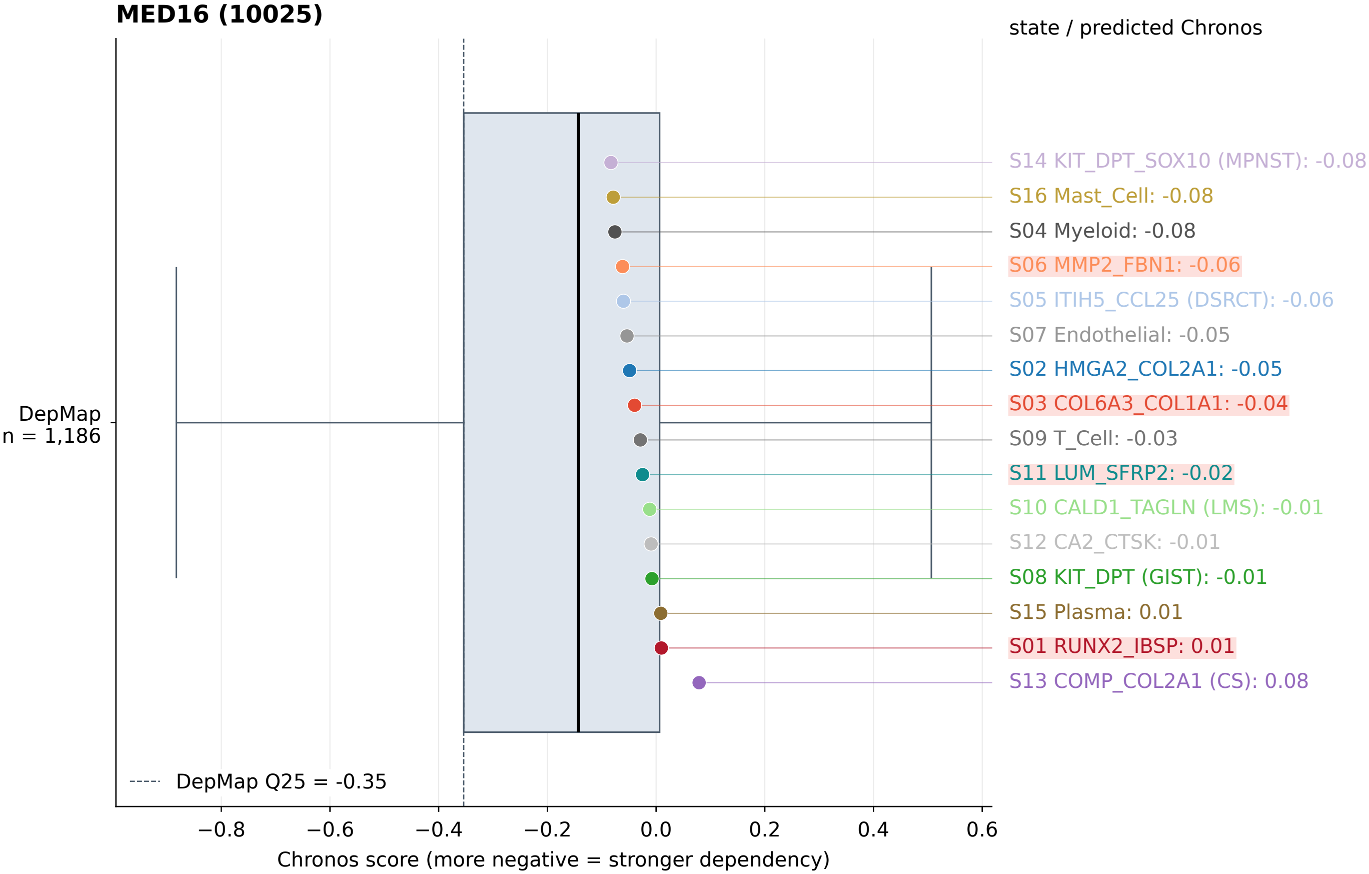

MED16 (10025)
state / predicted Chronos
S14 KIT_DPT_SOX10 (MPNST): -0.08
S16 Mast_Cell: -0.08
S04 Myeloid: -0.08
S06 MMP2_FBN1: -0.06
S05 ITIH5_CCL25 (DSRCT): -0.06
S07 Endothelial: -0.05
S02 HMGA2_COL2A1: -0.05
S03 COL6A3_COL1A1: -0.04
S09 T_Cell: -0.03
S11 LUM_SFRP2: -0.02
S10 CALD1_TAGLN (LMS): -0.01
S12 CA2_CTSK: -0.01
S08 KIT_DPT (GIST): -0.01
S15 Plasma: 0.01
S01 RUNX2_IBSP: 0.01
S13 COMP_COL2A1 (CS): 0.08
DepMap
n = 1,186
DepMap Q25 = -0.35
−0.8 −0.6 −0.4 −0.2 0.0 0.2 0.4 0.6
Chronos score (more negative = stronger dependency)

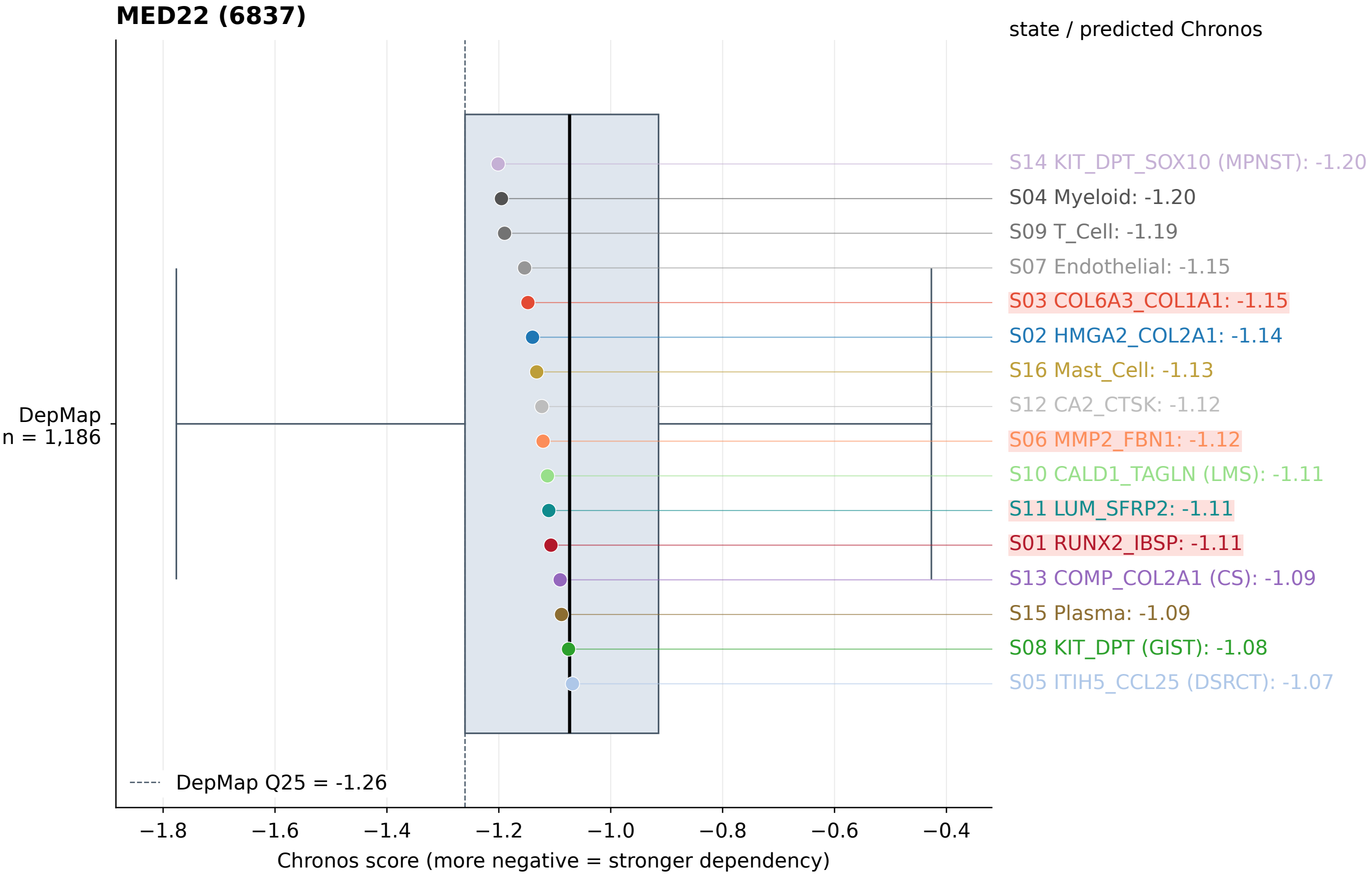

MED22 (6837)
state / predicted Chronos
S14 KIT_DPT_SOX10 (MPNST): -1.20
S04 Myeloid: -1.20
S09 T_Cell: -1.19
S07 Endothelial: -1.15
S03 COL6A3_COL1A1: -1.15
S02 HMGA2_COL2A1: -1.14
S16 Mast_Cell: -1.13
S12 CA2_CTSK: -1.12
S06 MMP2_FBN1: -1.12
S10 CALD1_TAGLN (LMS): -1.11
S11 LUM_SFRP2: -1.11
S01 RUNX2_IBSP: -1.11
S13 COMP_COL2A1 (CS): -1.09
S15 Plasma: -1.09
S08 KIT_DPT (GIST): -1.08
S05 ITIH5_CCL25 (DSRCT): -1.07
DepMap
n = 1,186
DepMap Q25 = -1.26
−1.8 −1.6 −1.4 −1.2 −1.0 −0.8 −0.6 −0.4
Chronos score (more negative = stronger dependency)

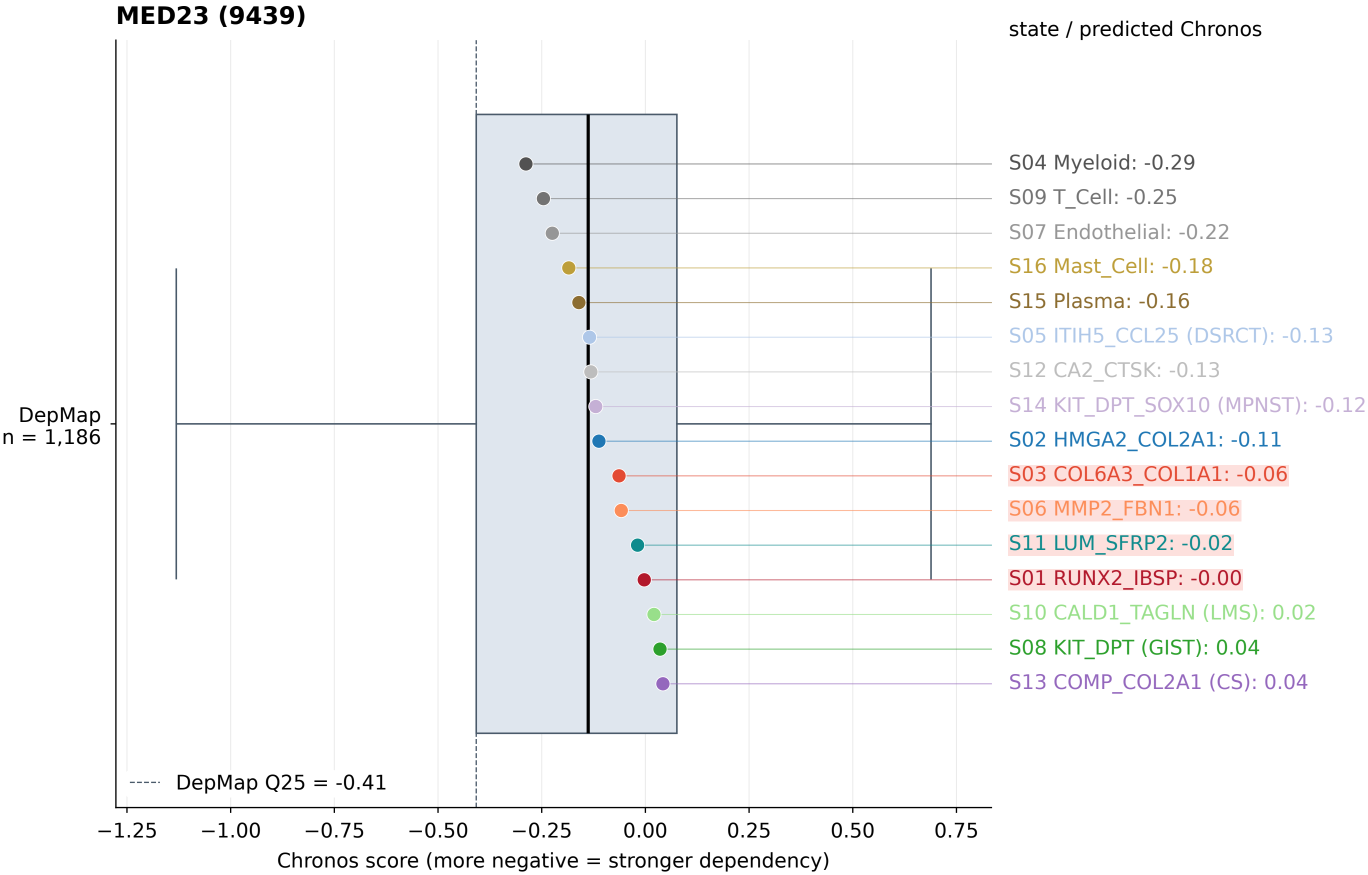

MED23 (9439)
state / predicted Chronos
S04 Myeloid: -0.29
S09 T_Cell: -0.25
S07 Endothelial: -0.22
S16 Mast_Cell: -0.18
S15 Plasma: -0.16
S05 ITIH5_CCL25 (DSRCT): -0.13
S12 CA2_CTSK: -0.13
S14 KIT_DPT_SOX10 (MPNST): -0.12
S02 HMGA2_COL2A1: -0.11
S03 COL6A3_COL1A1: -0.06
S06 MMP2_FBN1: -0.06
S11 LUM_SFRP2: -0.02
S01 RUNX2_IBSP: -0.00
S10 CALD1_TAGLN (LMS): 0.02
S08 KIT_DPT (GIST): 0.04
S13 COMP_COL2A1 (CS): 0.04
DepMap
n = 1,186
DepMap Q25 = -0.41
−1.25 −1.00 −0.75 −0.50 −0.25 0.00 0.25 0.50 0.75
Chronos score (more negative = stronger dependency)

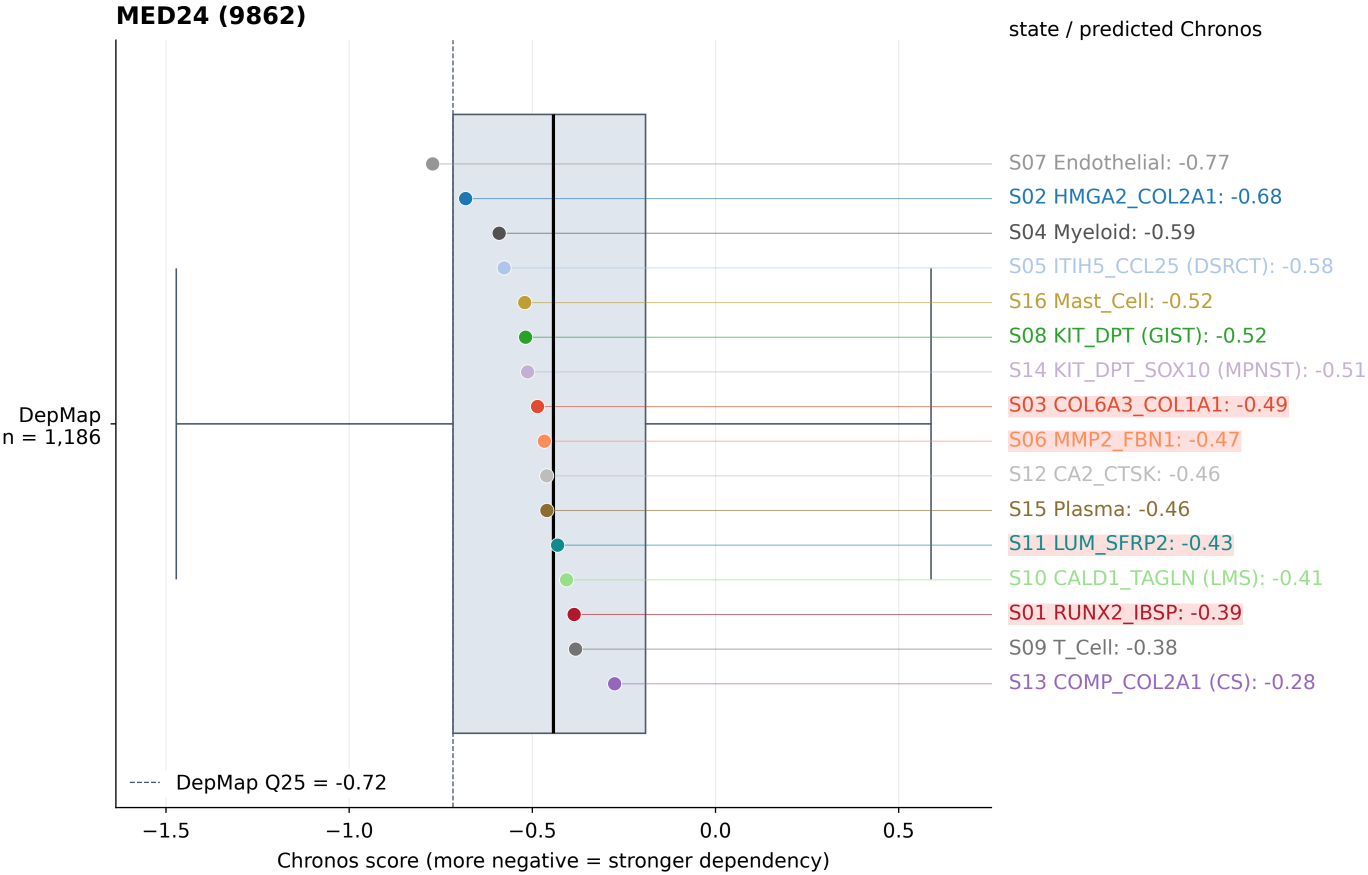

MED24 (9862)
state / predicted Chronos
DepMap
n = 1,186
S07 Endothelial: -0.77
S02 HMGA2_COL2A1: -0.68
S04 Myeloid: -0.59
S05 ITIH5_CCL25 (DSRCT): -0.58
S16 Mast_Cell: -0.52
S08 KIT_DPT (GIST): -0.52
S14 KIT_DPT_SOX10 (MPNST): -0.51
S03 COL6A3_COL1A1: -0.49
S06 MMP2_FBN1: -0.47
S12 CA2_CTSK: -0.46
S15 Plasma: -0.46
S11 LUM_SFRP2: -0.43
S10 CALD1_TAGLN (LMS): -0.41
S01 RUNX2_IBSP: -0.39
S09 T_Cell: -0.38
S13 COMP_COL2A1 (CS): -0.28
DepMap Q25 = -0.72
−1.5
−1.0
−0.5
0.0
0.5
Chronos score (more negative = stronger dependency)

### METTL17 (64745)

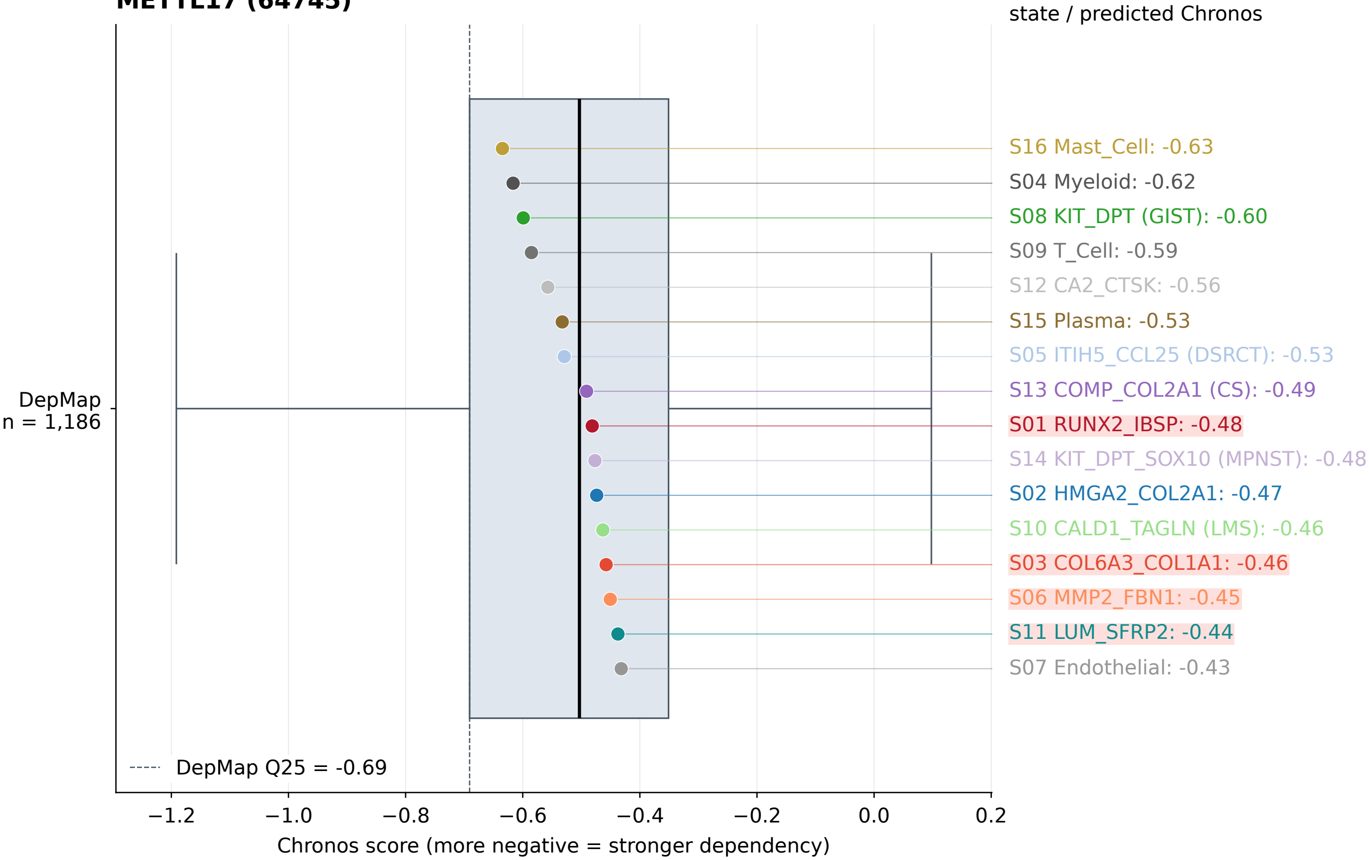

### MICOS10 (440574)

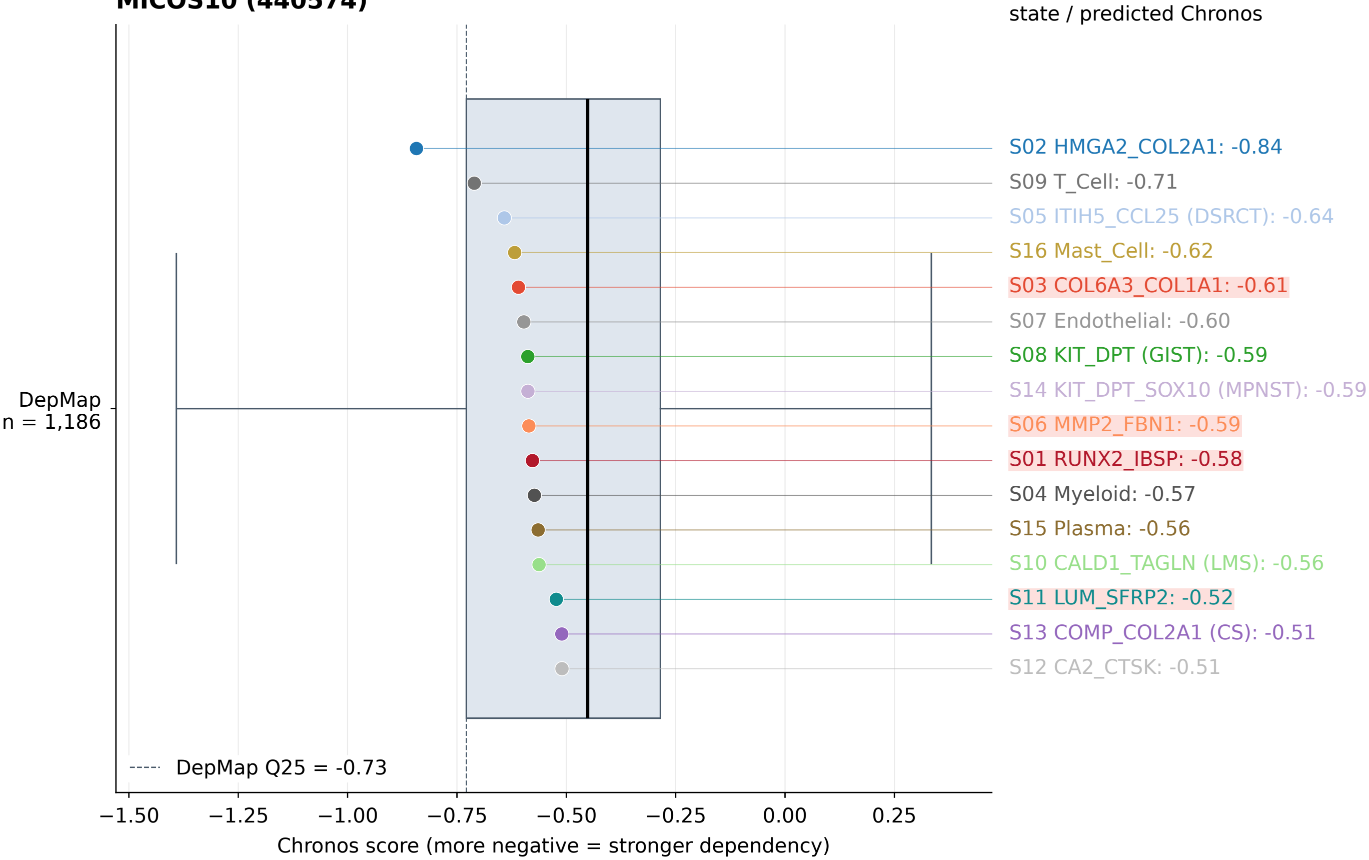

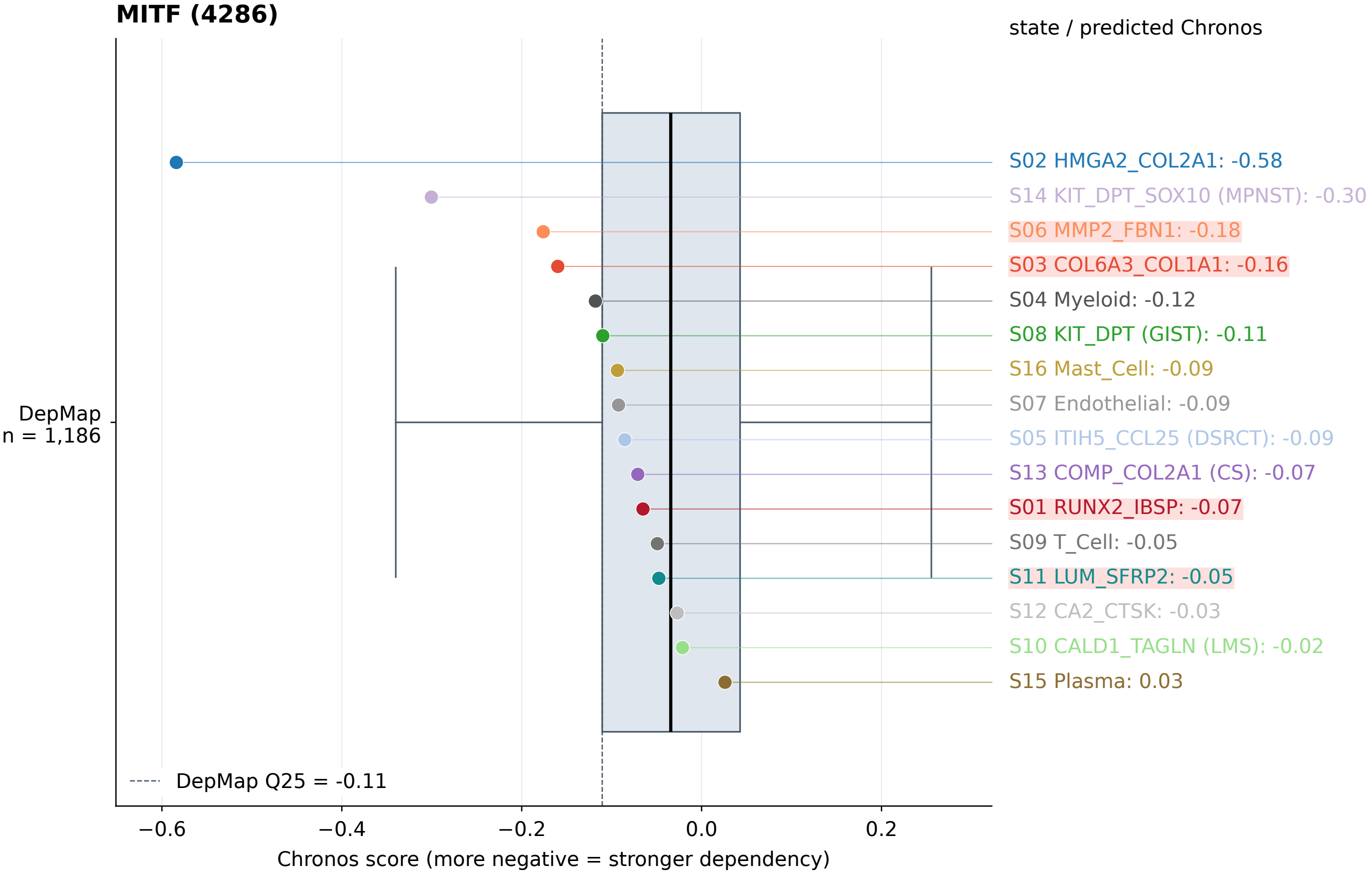

MITF (4286)
state / predicted Chronos
S02 HMGA2_COL2A1: -0.58
S14 KIT_DPT_SOX10 (MPNST): -0.30
S06 MMP2_FBN1: -0.18
S03 COL6A3_COL1A1: -0.16
S04 Myeloid: -0.12
S08 KIT_DPT (GIST): -0.11
S16 Mast_Cell: -0.09
S07 Endothelial: -0.09
S05 ITIH5_CCL25 (DSRCT): -0.09
S13 COMP_COL2A1 (CS): -0.07
S01 RUNX2_IBSP: -0.07
S09 T_Cell: -0.05
S11 LUM_SFRP2: -0.05
S12 CA2_CTSK: -0.03
S10 CALD1_TAGLN (LMS): -0.02
S15 Plasma: 0.03
DepMap
n = 1,186
DepMap Q25 = -0.11
−0.6
−0.4
−0.2
0.0
0.2
Chronos score (more negative = stronger dependency)

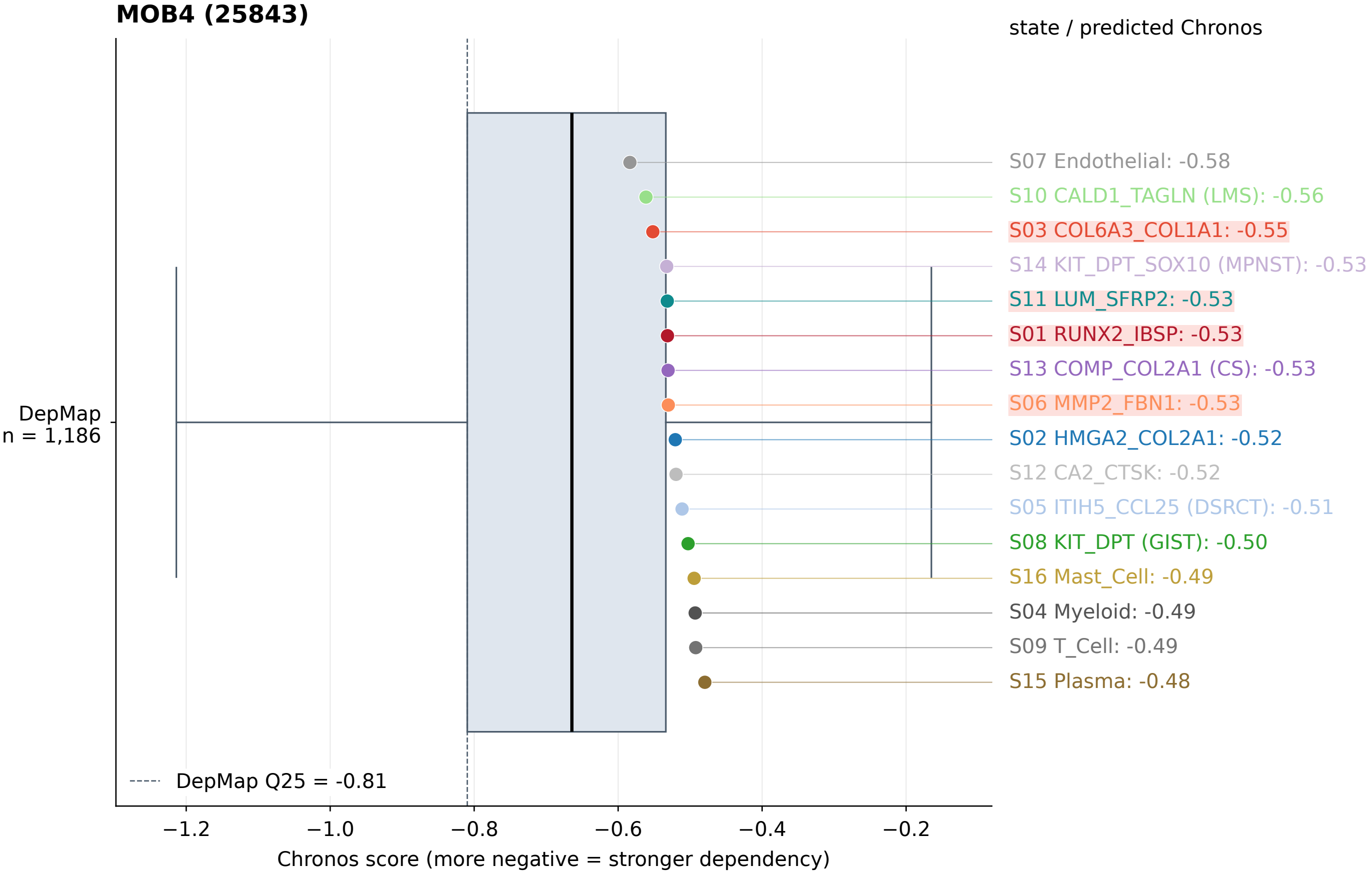

MOB4 (25843)
state / predicted Chronos
S07 Endothelial: -0.58
S10 CALD1_TAGLN (LMS): -0.56
S03 COL6A3_COL1A1: -0.55
S14 KIT_DPT_SOX10 (MPNST): -0.53
S11 LUM_SFRP2: -0.53
S01 RUNX2_IBSP: -0.53
S13 COMP_COL2A1 (CS): -0.53
S06 MMP2_FBN1: -0.53
S02 HMGA2_COL2A1: -0.52
S12 CA2_CTSK: -0.52
S05 ITIH5_CCL25 (DSRCT): -0.51
S08 KIT_DPT (GIST): -0.50
S16 Mast_Cell: -0.49
S04 Myeloid: -0.49
S09 T_Cell: -0.49
S15 Plasma: -0.48
DepMap
n = 1,186
DepMap Q25 = -0.81
−1.2 −1.0 −0.8 −0.6 −0.4 −0.2
Chronos score (more negative = stronger dependency)

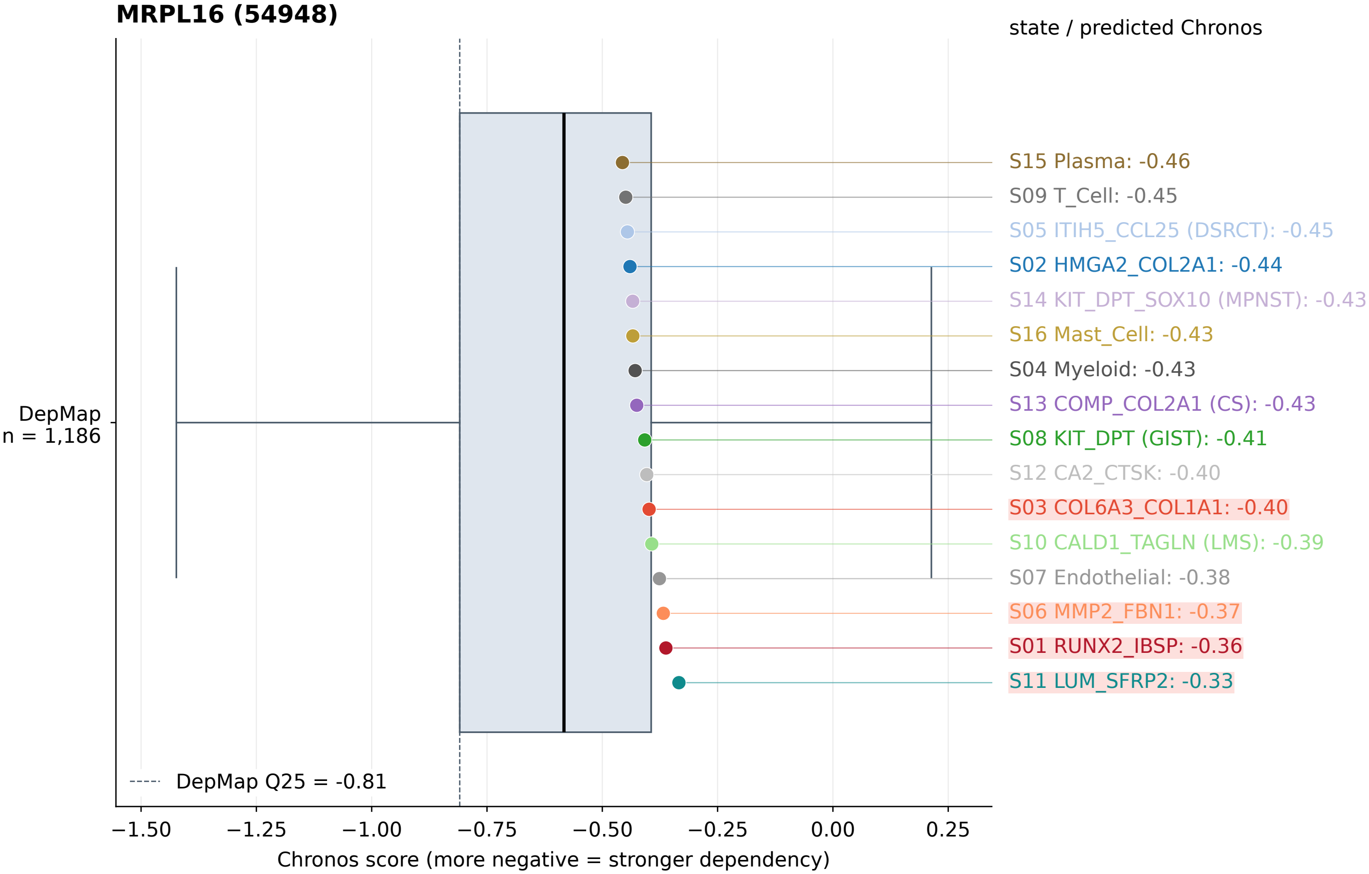

MRPL16 (54948)
state / predicted Chronos
S15 Plasma: -0.46
S09 T_Cell: -0.45
S05 ITIH5_CCL25 (DSRCT): -0.45
S02 HMGA2_COL2A1: -0.44
S14 KIT_DPT_SOX10 (MPNST): -0.43
S16 Mast_Cell: -0.43
S04 Myeloid: -0.43
S13 COMP_COL2A1 (CS): -0.43
S08 KIT_DPT (GIST): -0.41
S12 CA2_CTSK: -0.40
S03 COL6A3_COL1A1: -0.40
S10 CALD1_TAGLN (LMS): -0.39
S07 Endothelial: -0.38
S06 MMP2_FBN1: -0.37
S01 RUNX2_IBSP: -0.36
S11 LUM_SFRP2: -0.33
DepMap
n = 1,186
DepMap Q25 = -0.81
−1.50 −1.25 −1.00 −0.75 −0.50 −0.25 0.00 0.25
Chronos score (more negative = stronger dependency)

### MRPL18 (29074)

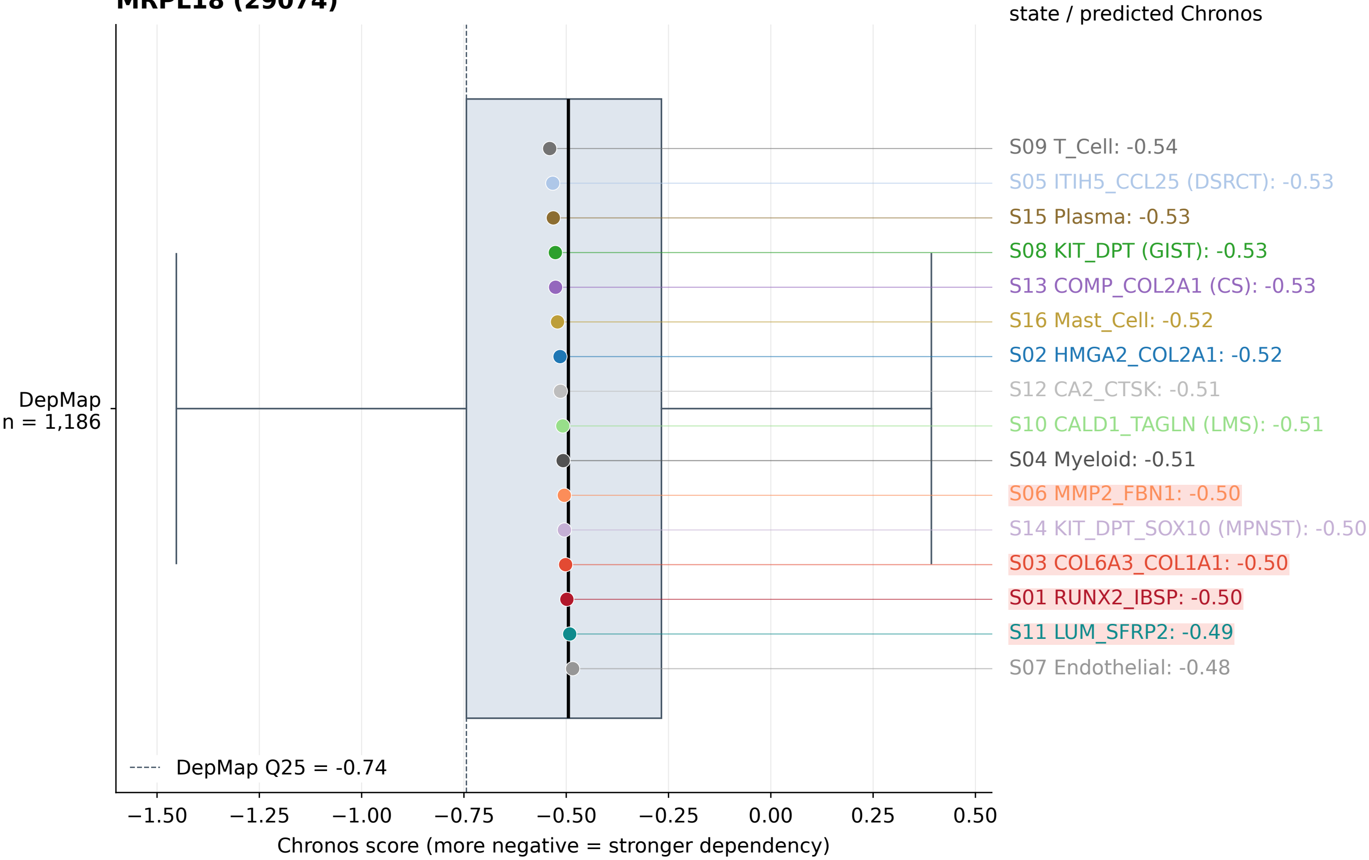

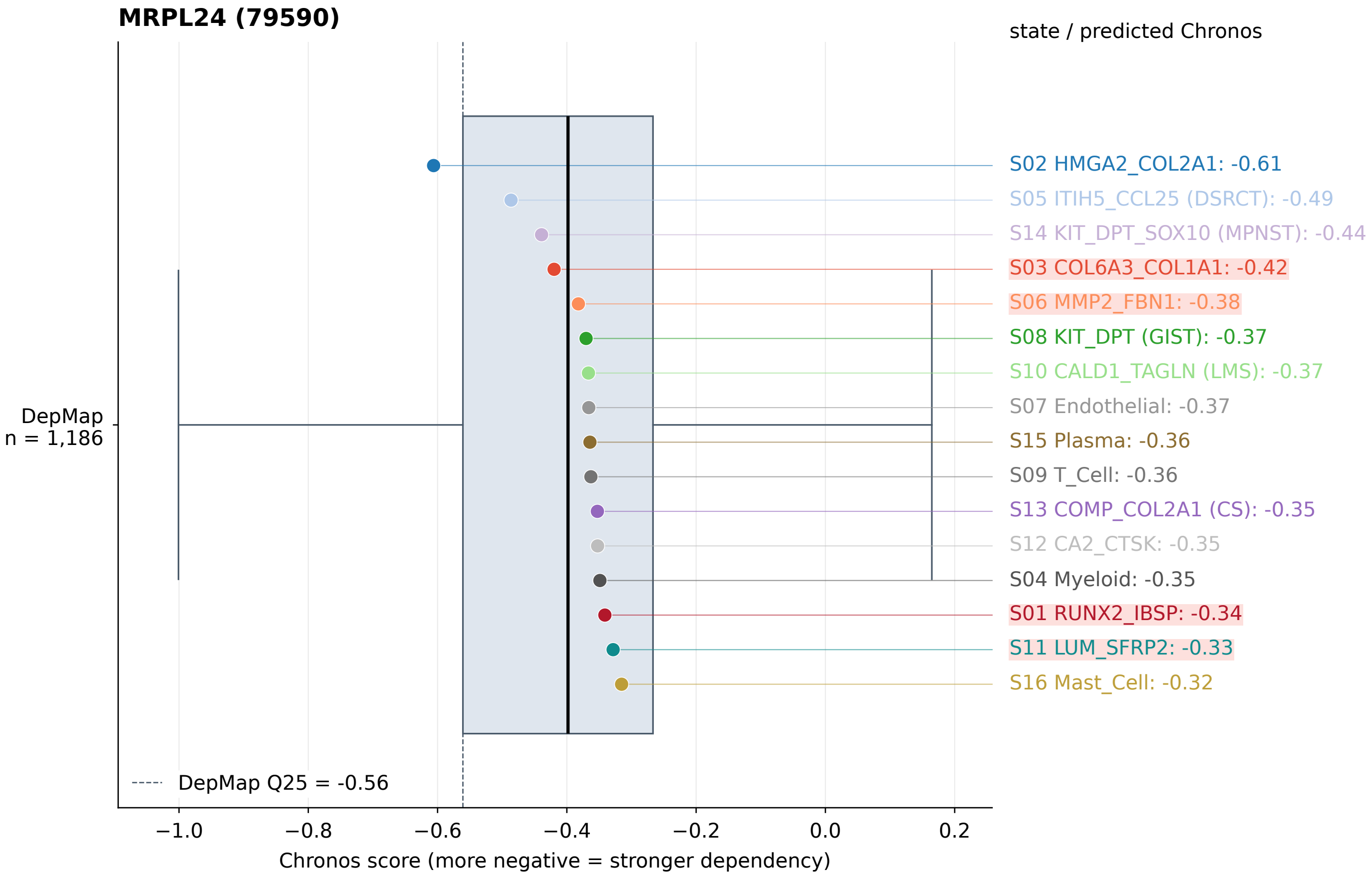

MRPL24 (79590)
state / predicted Chronos
S02 HMGA2_COL2A1: -0.61
S05 ITIH5_CCL25 (DSRCT): -0.49
S14 KIT_DPT_SOX10 (MPNST): -0.44
S03 COL6A3_COL1A1: -0.42
S06 MMP2_FBN1: -0.38
S08 KIT_DPT (GIST): -0.37
S10 CALD1_TAGLN (LMS): -0.37
S07 Endothelial: -0.37
S15 Plasma: -0.36
S09 T_Cell: -0.36
S13 COMP_COL2A1 (CS): -0.35
S12 CA2_CTSK: -0.35
S04 Myeloid: -0.35
S01 RUNX2_IBSP: -0.34
S11 LUM_SFRP2: -0.33
S16 Mast_Cell: -0.32
DepMap
n = 1,186
DepMap Q25 = -0.56
−1.0 −0.8 −0.6 −0.4 −0.2 0.0 0.2
Chronos score (more negative = stronger dependency)

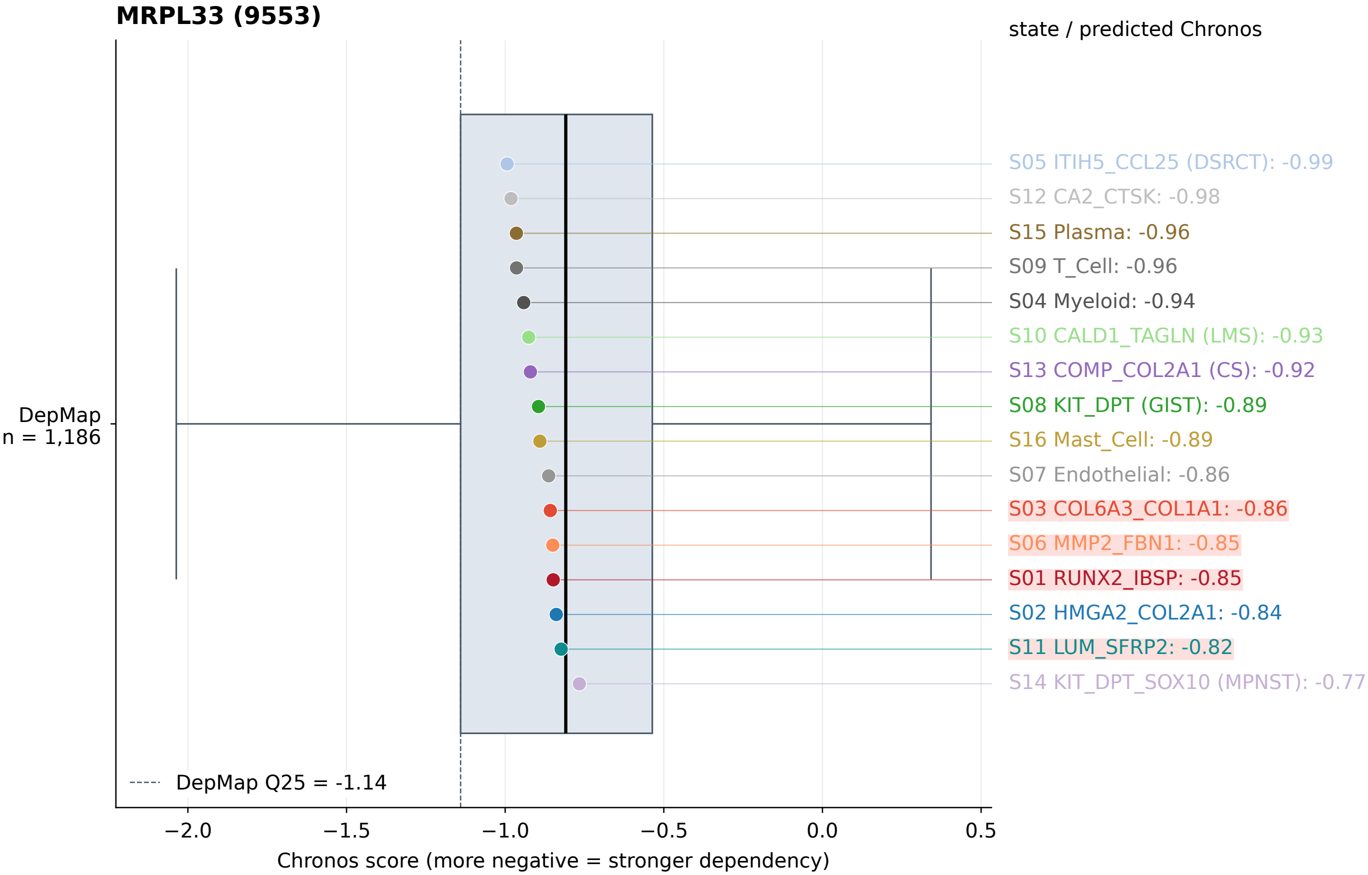

MRPL33 (9553)
state / predicted Chronos
S05 ITIH5_CCL25 (DSRCT): -0.99
S12 CA2_CTSK: -0.98
S15 Plasma: -0.96
S09 T_Cell: -0.96
S04 Myeloid: -0.94
S10 CALD1_TAGLN (LMS): -0.93
S13 COMP_COL2A1 (CS): -0.92
S08 KIT_DPT (GIST): -0.89
S16 Mast_Cell: -0.89
S07 Endothelial: -0.86
S03 COL6A3_COL1A1: -0.86
S06 MMP2_FBN1: -0.85
S01 RUNX2_IBSP: -0.85
S02 HMGA2_COL2A1: -0.84
S11 LUM_SFRP2: -0.82
S14 KIT_DPT_SOX10 (MPNST): -0.77
DepMap
n = 1,186
DepMap Q25 = -1.14
−2.0
−1.5
−1.0
−0.5
0.0
0.5
Chronos score (more negative = stronger dependency)

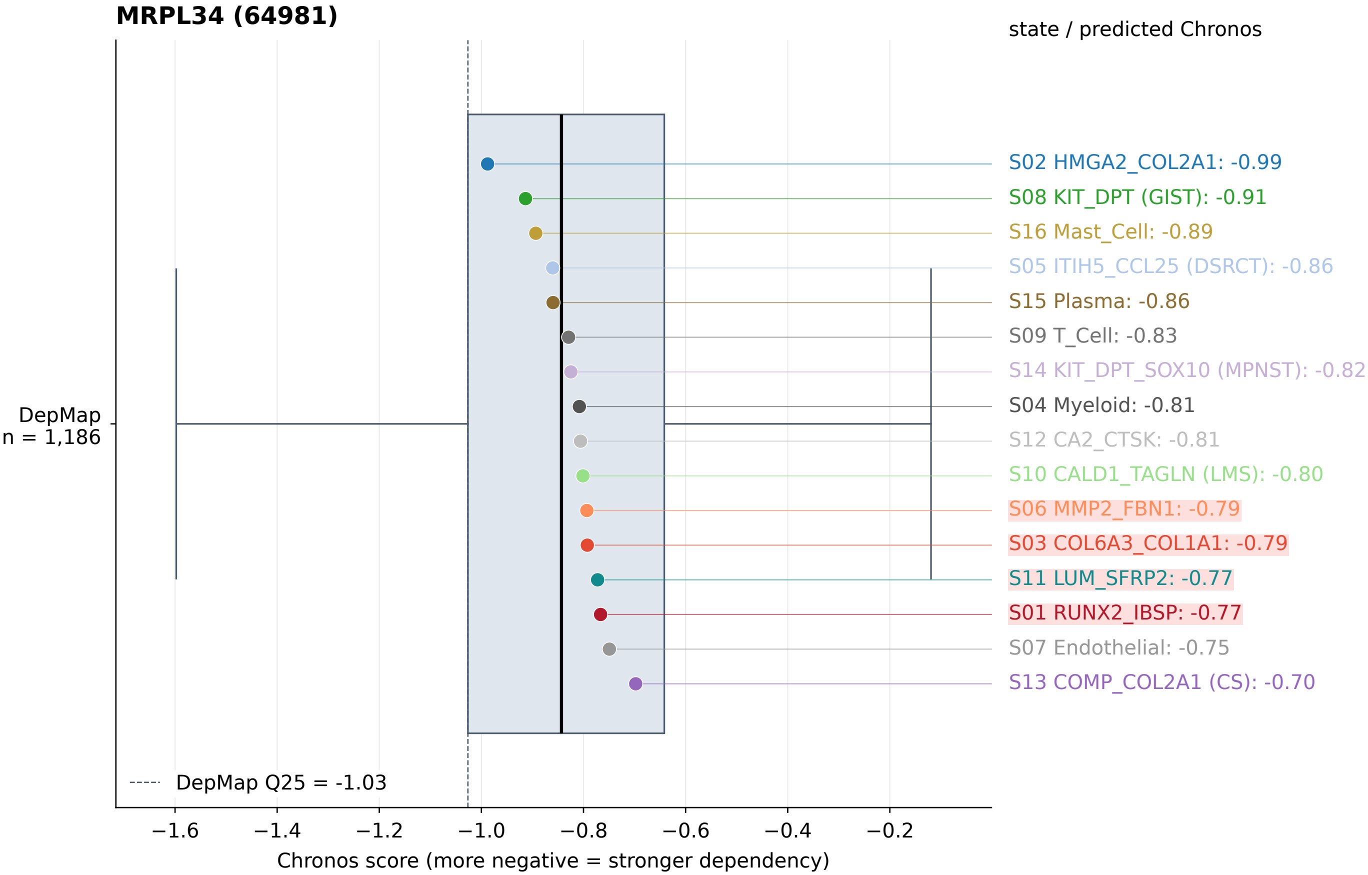

MRPL34 (64981)
state / predicted Chronos
S02 HMGA2_COL2A1: -0.99
S08 KIT_DPT (GIST): -0.91
S16 Mast_Cell: -0.89
S05 ITIH5_CCL25 (DSRCT): -0.86
S15 Plasma: -0.86
S09 T_Cell: -0.83
S14 KIT_DPT_SOX10 (MPNST): -0.82
S04 Myeloid: -0.81
S12 CA2_CTSK: -0.81
S10 CALD1_TAGLN (LMS): -0.80
S06 MMP2_FBN1: -0.79
S03 COL6A3_COL1A1: -0.79
S11 LUM_SFRP2: -0.77
S01 RUNX2_IBSP: -0.77
S07 Endothelial: -0.75
S13 COMP_COL2A1 (CS): -0.70
DepMap
n = 1,186
DepMap Q25 = -1.03
−1.6 −1.4 −1.2 −1.0 −0.8 −0.6 −0.4 −0.2
Chronos score (more negative = stronger dependency)

### MRPL48 (51642)

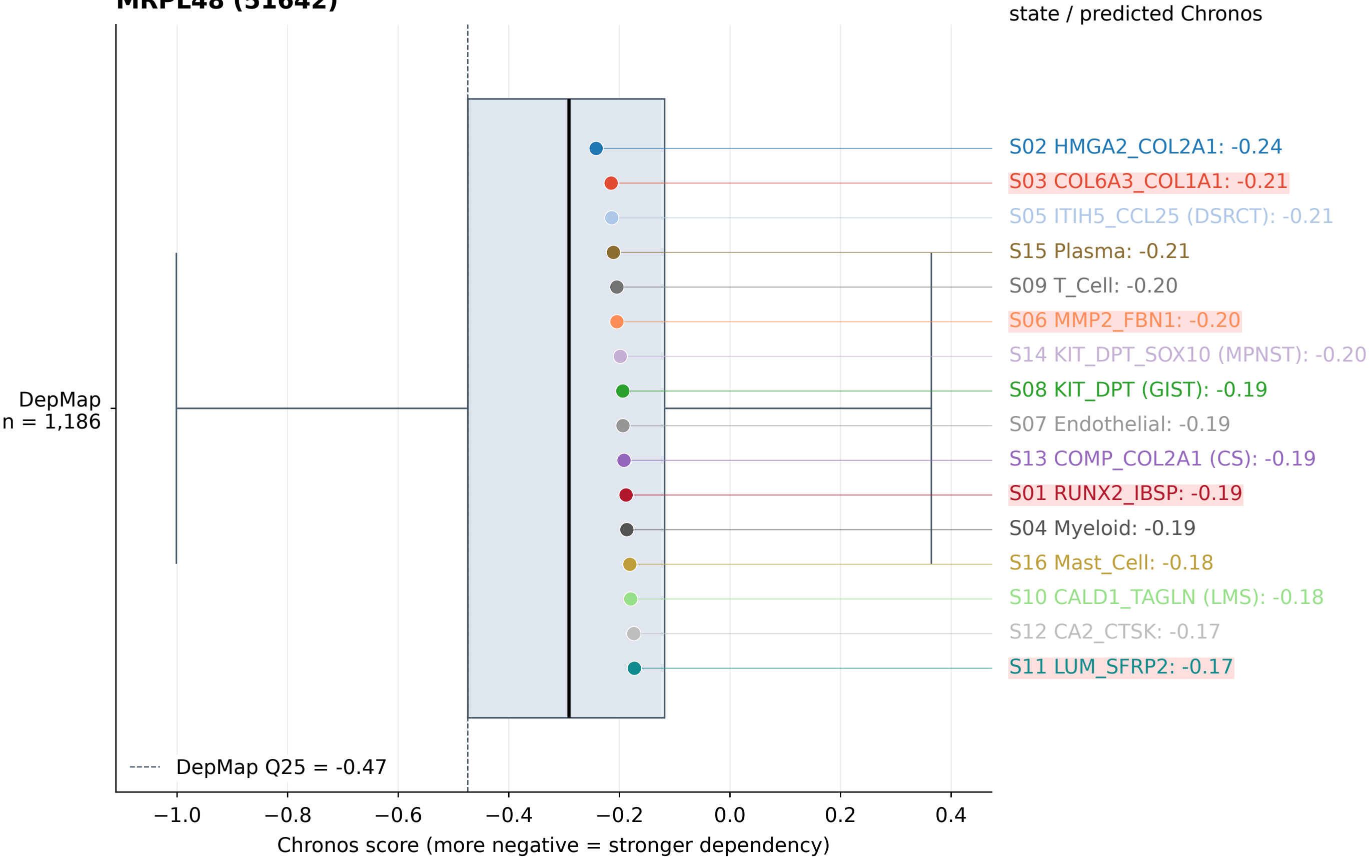

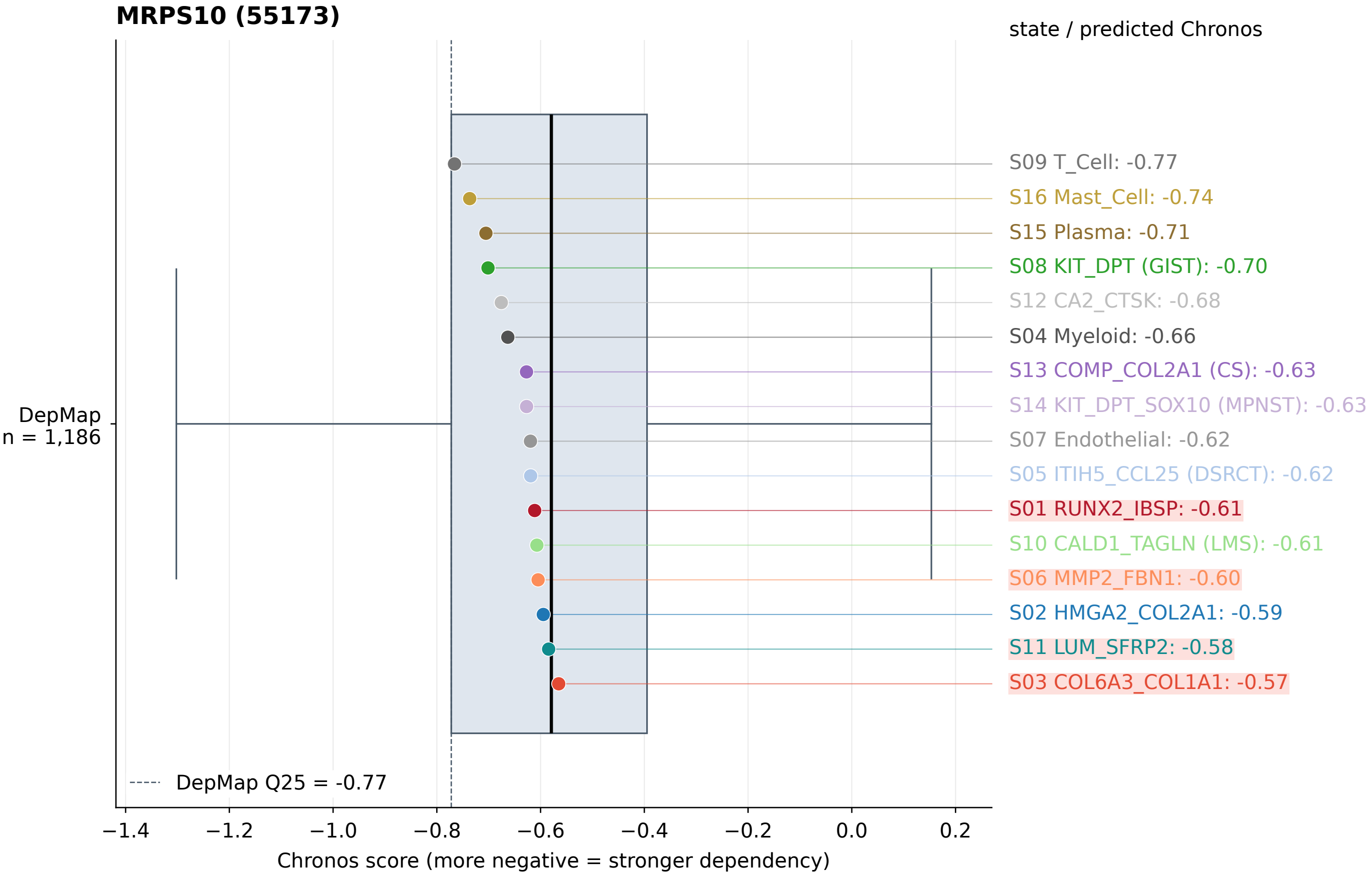

MRPS10 (55173)
state / predicted Chronos
S09 T_Cell: -0.77
S16 Mast_Cell: -0.74
S15 Plasma: -0.71
S08 KIT_DPT (GIST): -0.70
S12 CA2_CTSK: -0.68
S04 Myeloid: -0.66
S13 COMP_COL2A1 (CS): -0.63
S14 KIT_DPT_SOX10 (MPNST): -0.63
S07 Endothelial: -0.62
S05 ITIH5_CCL25 (DSRCT): -0.62
S01 RUNX2_IBSP: -0.61
S10 CALD1_TAGLN (LMS): -0.61
S06 MMP2_FBN1: -0.60
S02 HMGA2_COL2A1: -0.59
S11 LUM_SFRP2: -0.58
S03 COL6A3_COL1A1: -0.57
DepMap
n = 1,186
DepMap Q25 = -0.77
−1.4 −1.2 −1.0 −0.8 −0.6 −0.4 −0.2 0.0 0.2
Chronos score (more negative = stronger dependency)

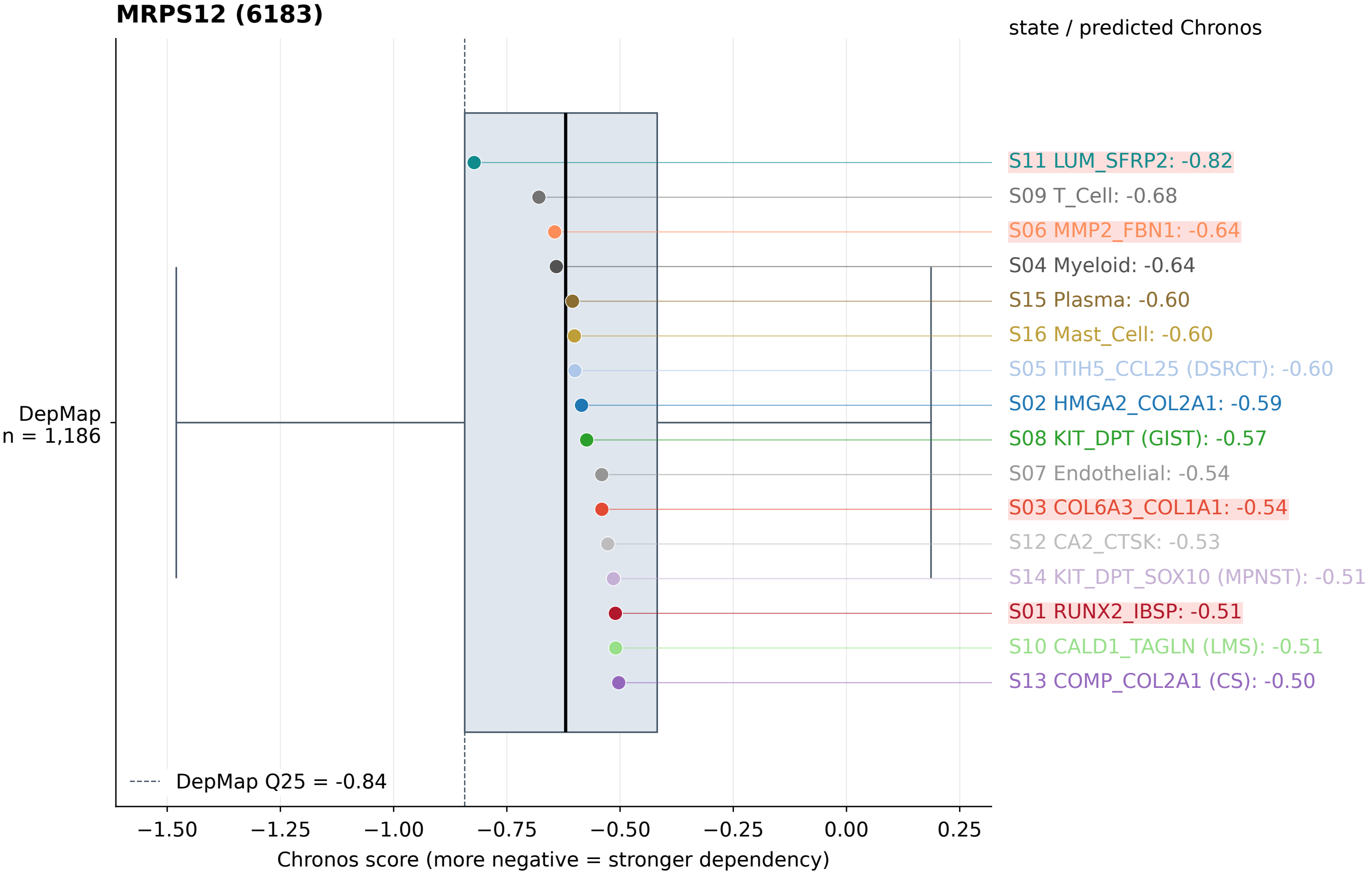

MRPS12 (6183)
state / predicted Chronos
S11 LUM_SFRP2: -0.82
S09 T_Cell: -0.68
S06 MMP2_FBN1: -0.64
S04 Myeloid: -0.64
S15 Plasma: -0.60
S16 Mast_Cell: -0.60
S05 ITIH5_CCL25 (DSRCT): -0.60
S02 HMGA2_COL2A1: -0.59
S08 KIT_DPT (GIST): -0.57
S07 Endothelial: -0.54
S03 COL6A3_COL1A1: -0.54
S12 CA2_CTSK: -0.53
S14 KIT_DPT_SOX10 (MPNST): -0.51
S01 RUNX2_IBSP: -0.51
S10 CALD1_TAGLN (LMS): -0.51
S13 COMP_COL2A1 (CS): -0.50
DepMap
n = 1,186
DepMap Q25 = -0.84
−1.50 −1.25 −1.00 −0.75 −0.50 −0.25 0.00 0.25
Chronos score (more negative = stronger dependency)

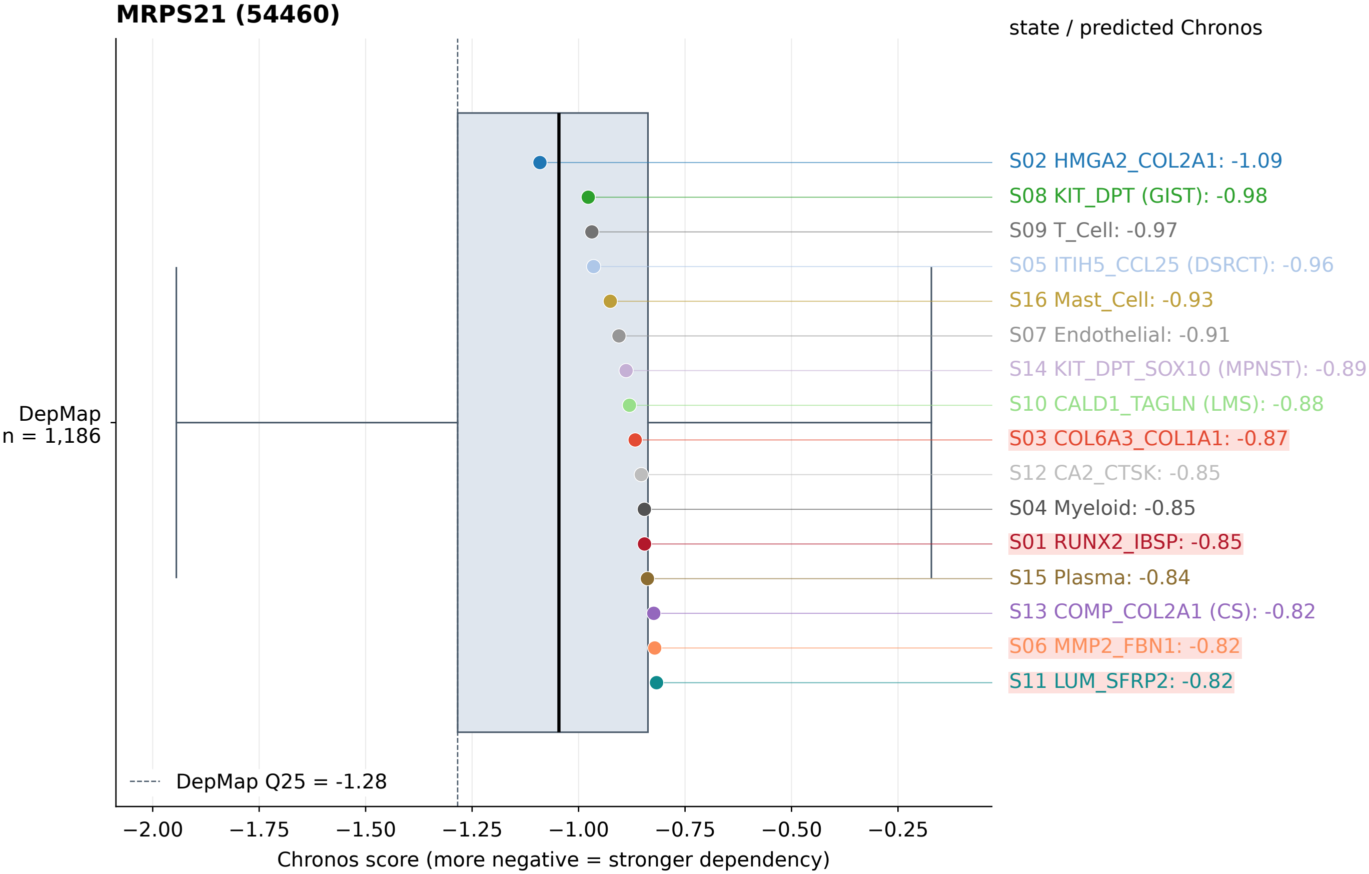

MRPS21 (54460)
state / predicted Chronos
S02 HMGA2_COL2A1: -1.09
S08 KIT_DPT (GIST): -0.98
S09 T_Cell: -0.97
S05 ITIH5_CCL25 (DSRCT): -0.96
S16 Mast_Cell: -0.93
S07 Endothelial: -0.91
S14 KIT_DPT_SOX10 (MPNST): -0.89
S10 CALD1_TAGLN (LMS): -0.88
S03 COL6A3_COL1A1: -0.87
S12 CA2_CTSK: -0.85
S04 Myeloid: -0.85
S01 RUNX2_IBSP: -0.85
S15 Plasma: -0.84
S13 COMP_COL2A1 (CS): -0.82
S06 MMP2_FBN1: -0.82
S11 LUM_SFRP2: -0.82
DepMap
n = 1,186
DepMap Q25 = -1.28
−2.00
−1.75
−1.50
−1.25
−1.00
−0.75
−0.50
−0.25
Chronos score (more negative = stronger dependency)

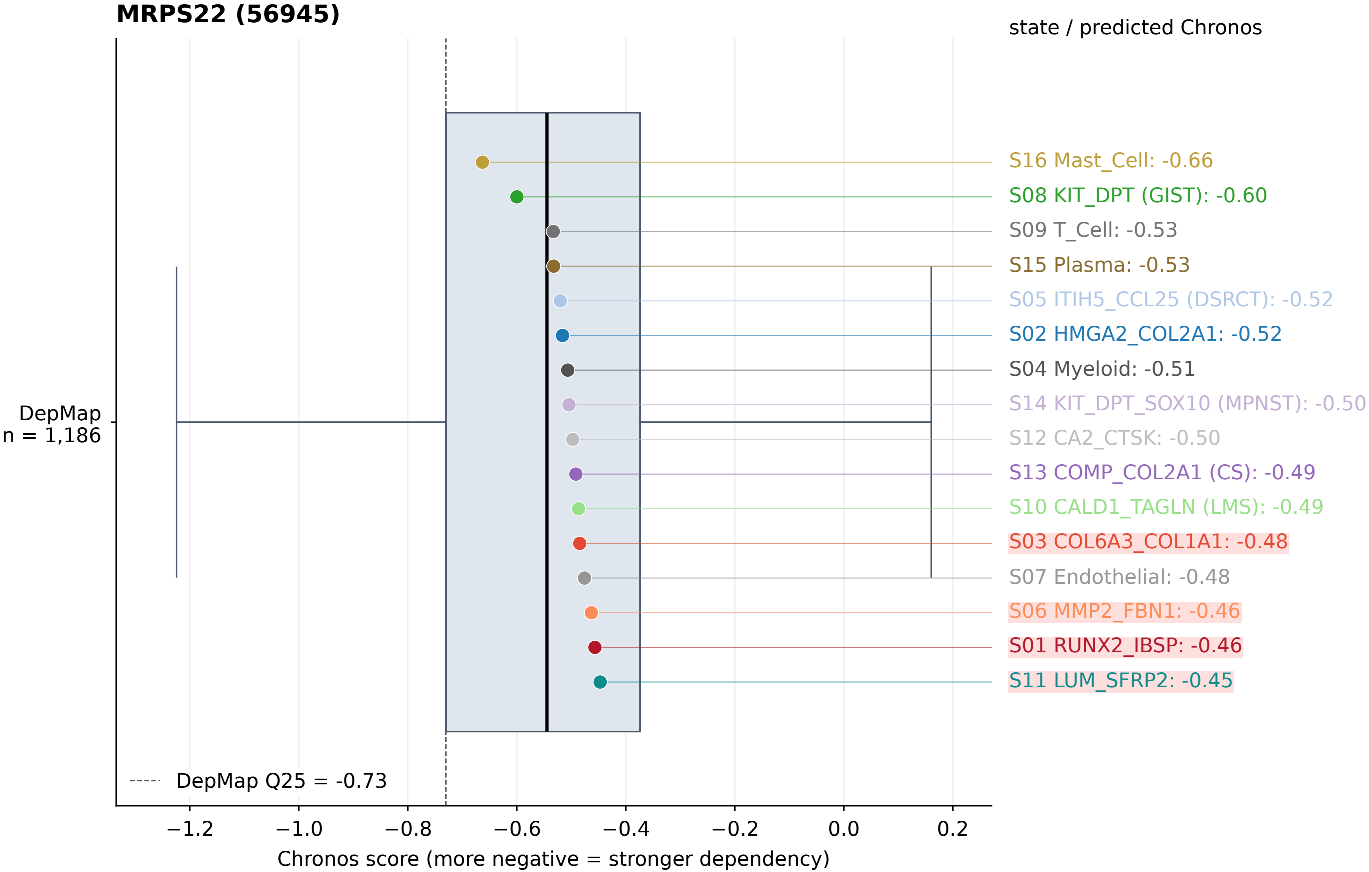

MRPS22 (56945)
state / predicted Chronos
S16 Mast_Cell: -0.66
S08 KIT_DPT (GIST): -0.60
S09 T_Cell: -0.53
S15 Plasma: -0.53
S05 ITIH5_CCL25 (DSRCT): -0.52
S02 HMGA2_COL2A1: -0.52
S04 Myeloid: -0.51
S14 KIT_DPT_SOX10 (MPNST): -0.50
S12 CA2_CTSK: -0.50
S13 COMP_COL2A1 (CS): -0.49
S10 CALD1_TAGLN (LMS): -0.49
S03 COL6A3_COL1A1: -0.48
S07 Endothelial: -0.48
S06 MMP2_FBN1: -0.46
S01 RUNX2_IBSP: -0.46
S11 LUM_SFRP2: -0.45
DepMap
n = 1,186
DepMap Q25 = -0.73
−1.2
−1.0
−0.8
−0.6
−0.4
−0.2
0.0
0.2
Chronos score (more negative = stronger dependency)

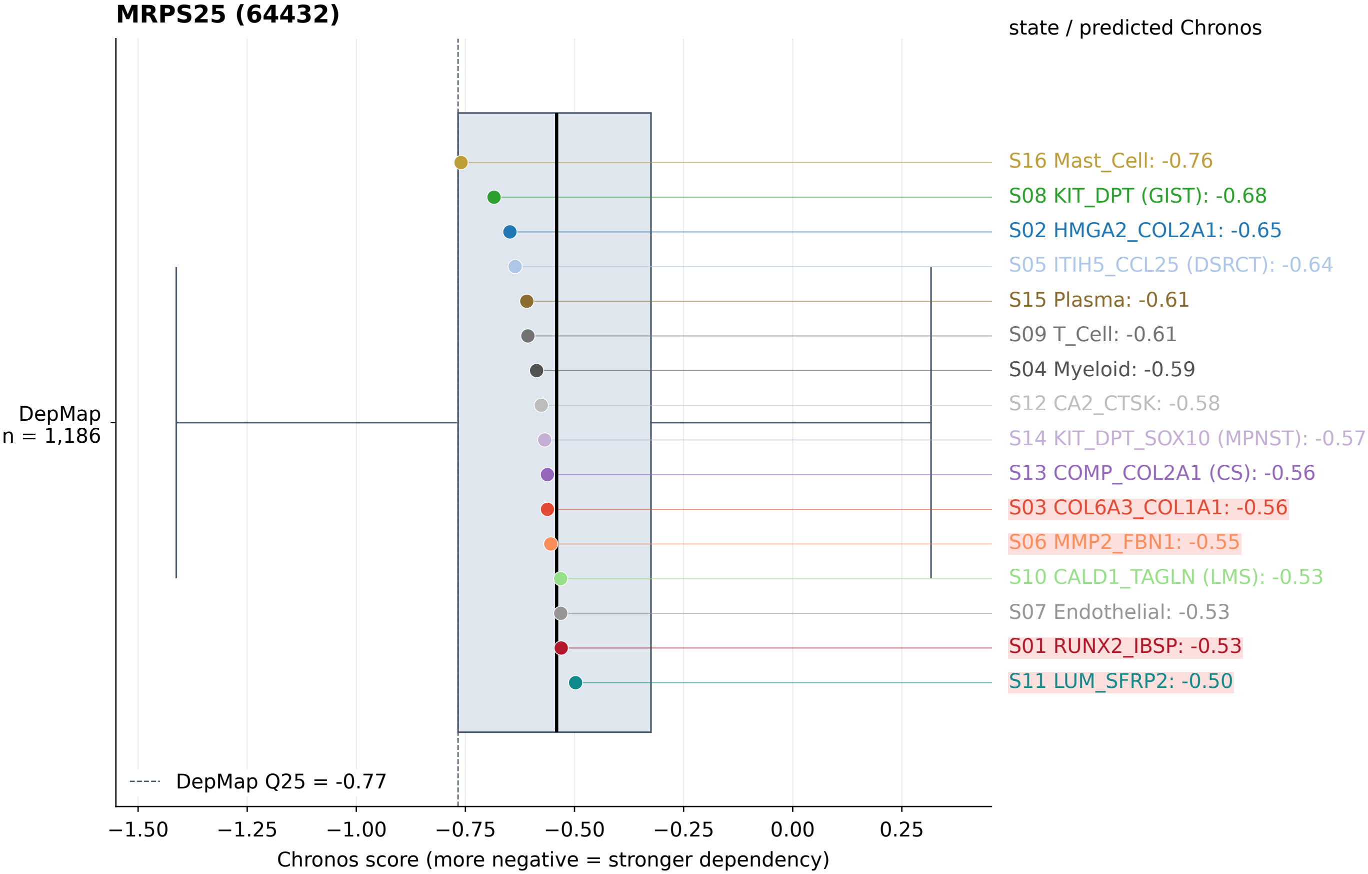

MRPS25 (64432)
state / predicted Chronos
S16 Mast_Cell: -0.76
S08 KIT_DPT (GIST): -0.68
S02 HMGA2_COL2A1: -0.65
S05 ITIH5_CCL25 (DSRCT): -0.64
S15 Plasma: -0.61
S09 T_Cell: -0.61
S04 Myeloid: -0.59
S12 CA2_CTSK: -0.58
S14 KIT_DPT_SOX10 (MPNST): -0.57
S13 COMP_COL2A1 (CS): -0.56
S03 COL6A3_COL1A1: -0.56
S06 MMP2_FBN1: -0.55
S10 CALD1_TAGLN (LMS): -0.53
S07 Endothelial: -0.53
S01 RUNX2_IBSP: -0.53
S11 LUM_SFRP2: -0.50
DepMap
n = 1,186
DepMap Q25 = -0.77
−1.50 −1.25 −1.00 −0.75 −0.50 −0.25 0.00 0.25
Chronos score (more negative = stronger dependency)

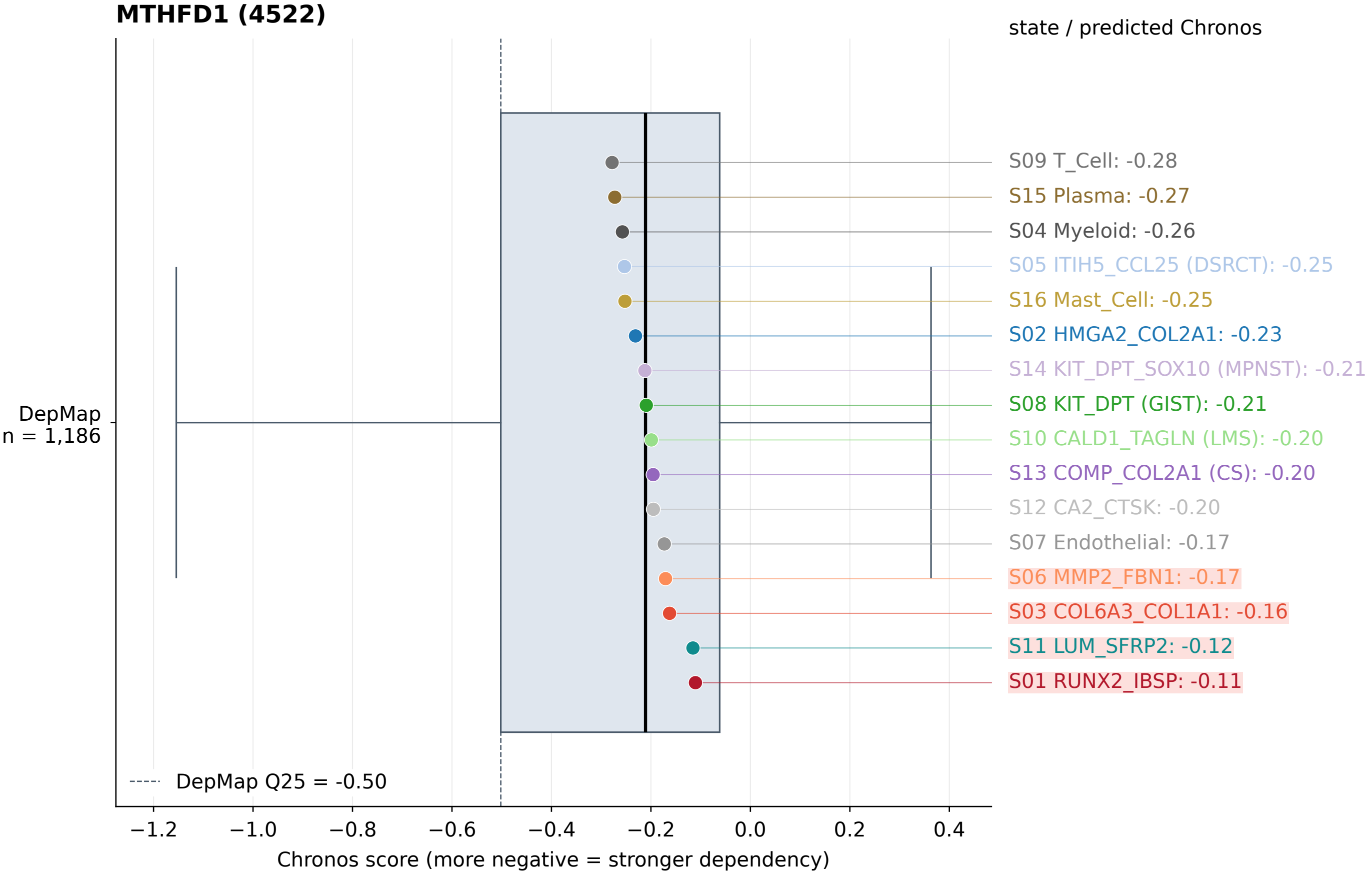

MTHFD1 (4522)
state / predicted Chronos
S09 T_Cell: -0.28
S15 Plasma: -0.27
S04 Myeloid: -0.26
S05 ITIH5_CCL25 (DSRCT): -0.25
S16 Mast_Cell: -0.25
S02 HMGA2_COL2A1: -0.23
S14 KIT_DPT_SOX10 (MPNST): -0.21
S08 KIT_DPT (GIST): -0.21
S10 CALD1_TAGLN (LMS): -0.20
S13 COMP_COL2A1 (CS): -0.20
S12 CA2_CTSK: -0.20
S07 Endothelial: -0.17
S06 MMP2_FBN1: -0.17
S03 COL6A3_COL1A1: -0.16
S11 LUM_SFRP2: -0.12
S01 RUNX2_IBSP: -0.11
DepMap
n = 1,186
DepMap Q25 = -0.50
−1.2 −1.0 −0.8 −0.6 −0.4 −0.2 0.0 0.2 0.4
Chronos score (more negative = stronger dependency)

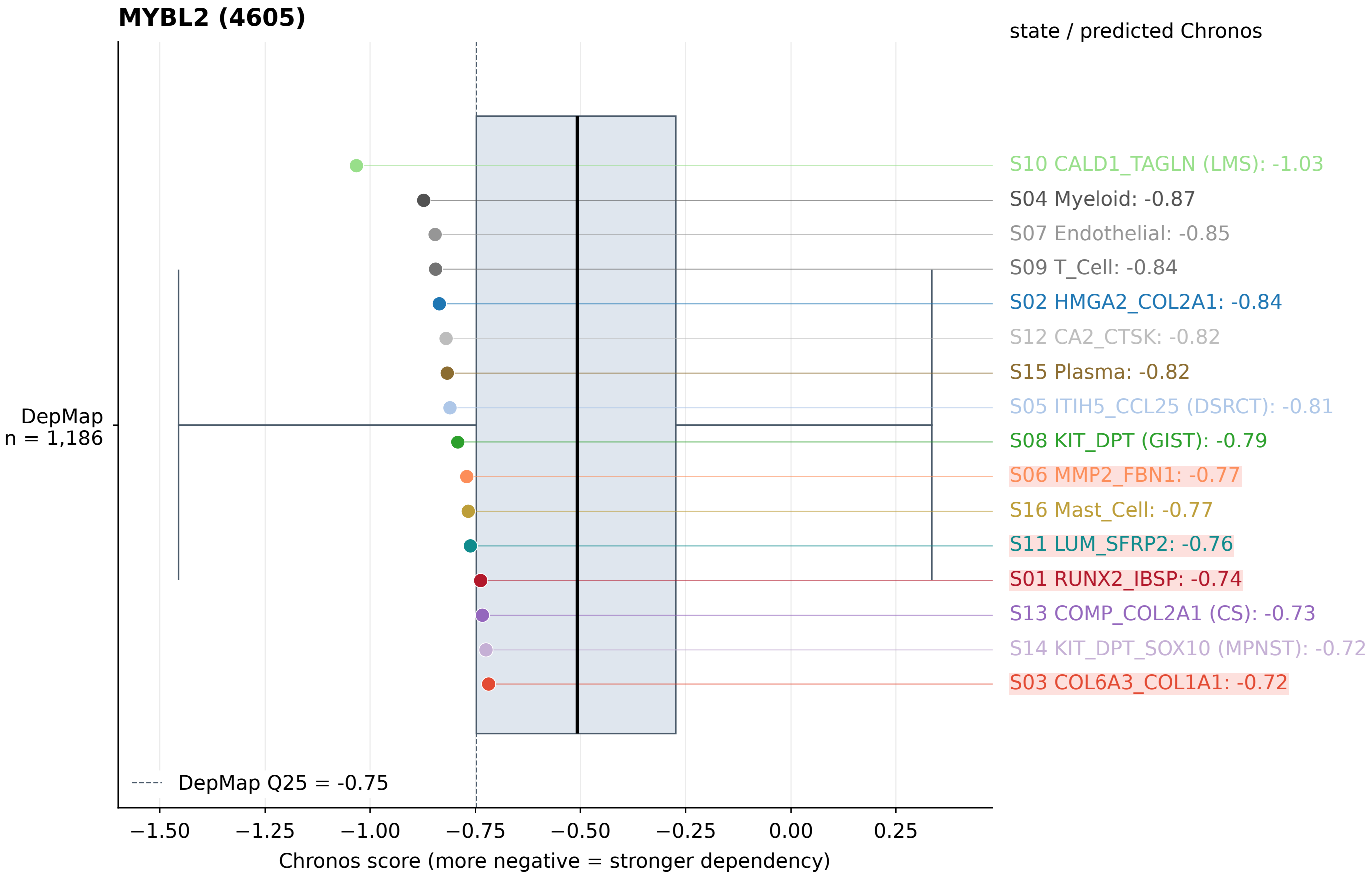

MYBL2 (4605)
state / predicted Chronos
S10 CALD1_TAGLN (LMS): -1.03
S04 Myeloid: -0.87
S07 Endothelial: -0.85
S09 T_Cell: -0.84
S02 HMGA2_COL2A1: -0.84
S12 CA2_CTSK: -0.82
S15 Plasma: -0.82
S05 ITIH5_CCL25 (DSRCT): -0.81
S08 KIT_DPT (GIST): -0.79
S06 MMP2_FBN1: -0.77
S16 Mast_Cell: -0.77
S11 LUM_SFRP2: -0.76
S01 RUNX2_IBSP: -0.74
S13 COMP_COL2A1 (CS): -0.73
S14 KIT_DPT_SOX10 (MPNST): -0.72
S03 COL6A3_COL1A1: -0.72
DepMap
n = 1,186
DepMap Q25 = -0.75
−1.50
−1.25
−1.00
−0.75
−0.50
−0.25
0.00
0.25
Chronos score (more negative = stronger dependency)

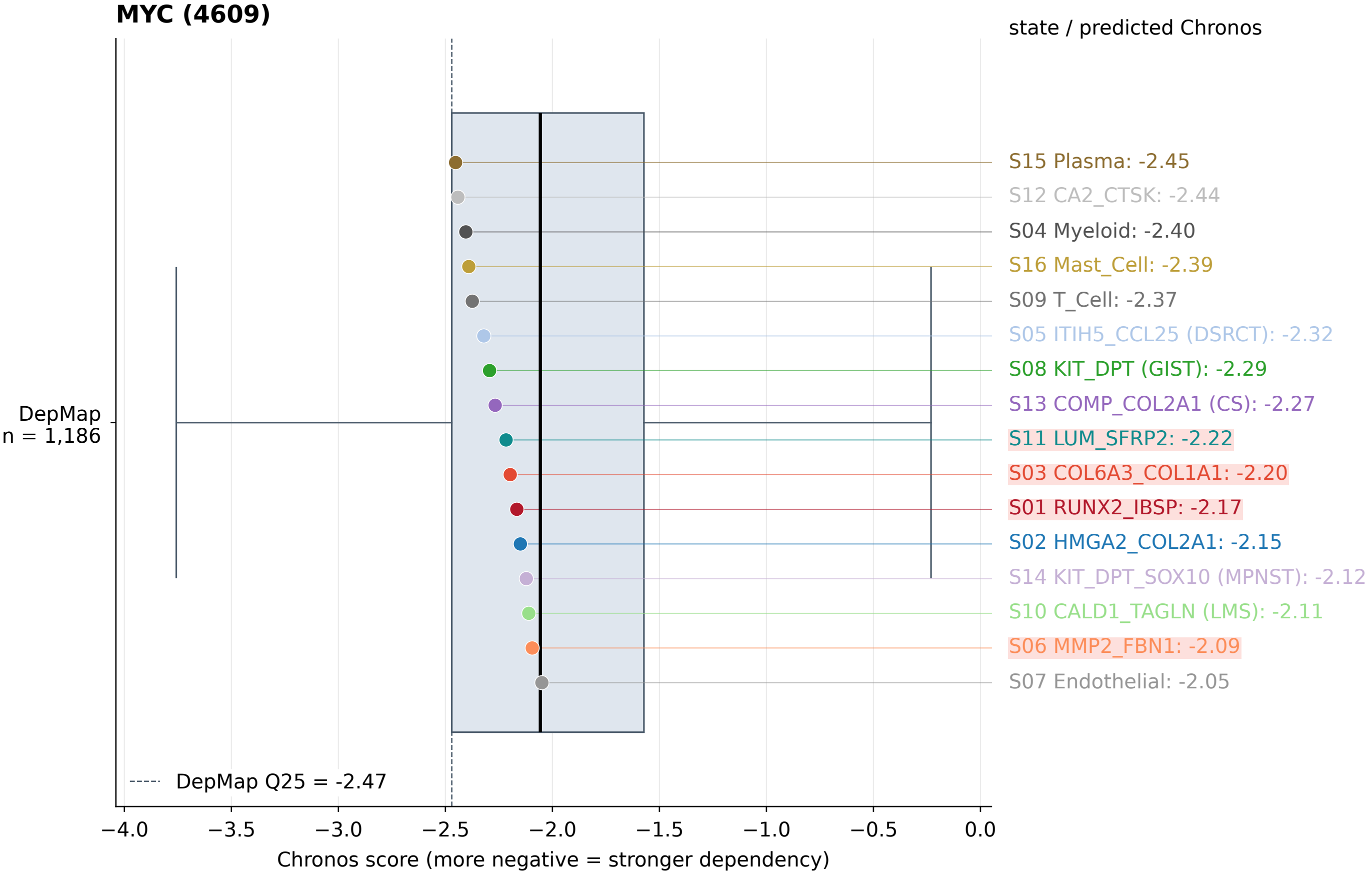

MYC (4609)
state / predicted Chronos
S15 Plasma: -2.45
S12 CA2_CTSK: -2.44
S04 Myeloid: -2.40
S16 Mast_Cell: -2.39
S09 T_Cell: -2.37
S05 ITIH5_CCL25 (DSRCT): -2.32
S08 KIT_DPT (GIST): -2.29
S13 COMP_COL2A1 (CS): -2.27
S11 LUM_SFRP2: -2.22
S03 COL6A3_COL1A1: -2.20
S01 RUNX2_IBSP: -2.17
S02 HMGA2_COL2A1: -2.15
S14 KIT_DPT_SOX10 (MPNST): -2.12
S10 CALD1_TAGLN (LMS): -2.11
S06 MMP2_FBN1: -2.09
S07 Endothelial: -2.05
DepMap
n = 1,186
DepMap Q25 = -2.47
−4.0 −3.5 −3.0 −2.5 −2.0 −1.5 −1.0 −0.5 0.0
Chronos score (more negative = stronger dependency)

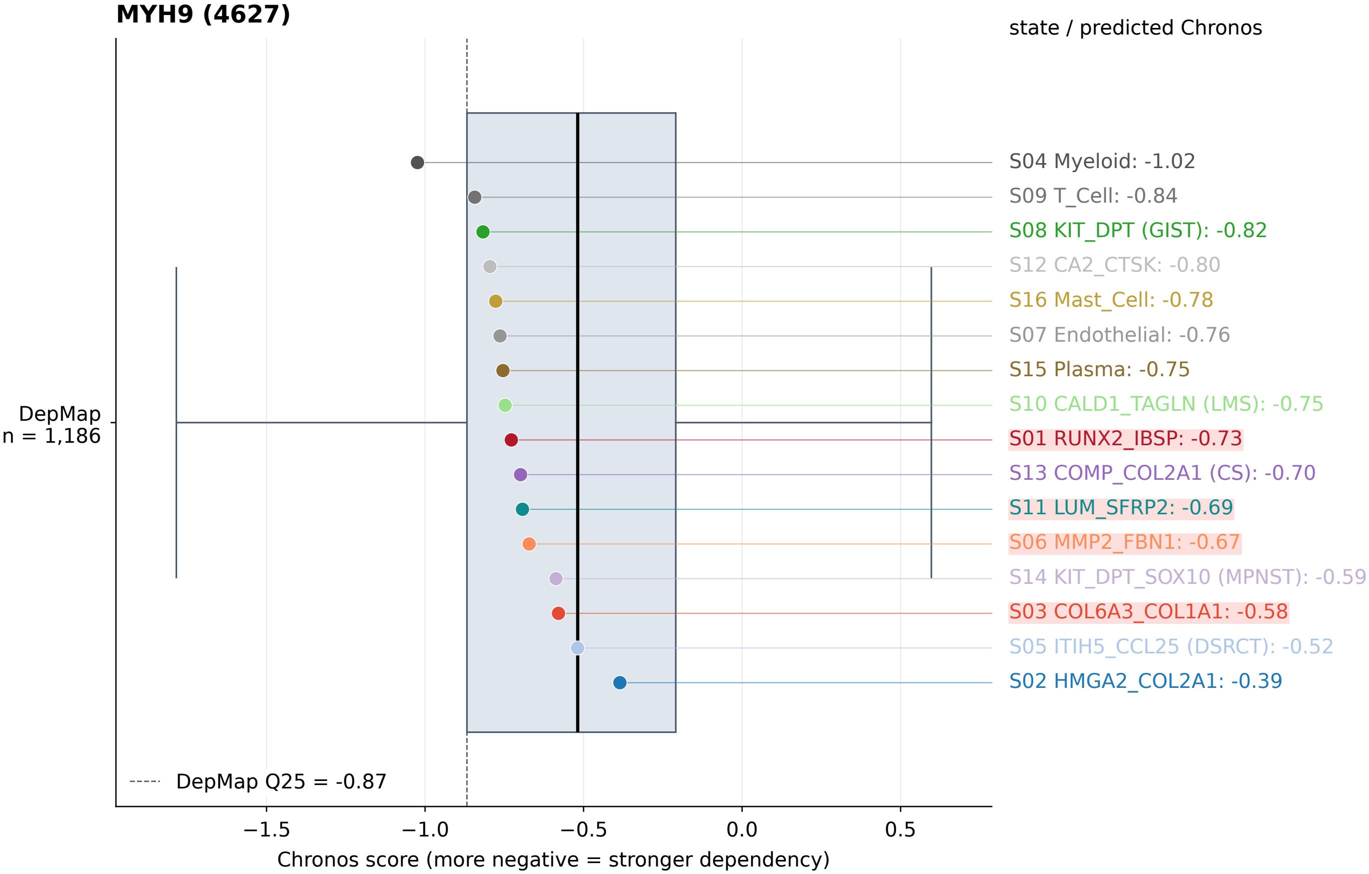

MYH9 (4627)
state / predicted Chronos
S04 Myeloid: -1.02
S09 T_Cell: -0.84
S08 KIT_DPT (GIST): -0.82
S12 CA2_CTSK: -0.80
S16 Mast_Cell: -0.78
S07 Endothelial: -0.76
S15 Plasma: -0.75
S10 CALD1_TAGLN (LMS): -0.75
S01 RUNX2_IBSP: -0.73
S13 COMP_COL2A1 (CS): -0.70
S11 LUM_SFRP2: -0.69
S06 MMP2_FBN1: -0.67
S14 KIT_DPT_SOX10 (MPNST): -0.59
S03 COL6A3_COL1A1: -0.58
S05 ITIH5_CCL25 (DSRCT): -0.52
S02 HMGA2_COL2A1: -0.39
DepMap
n = 1,186
DepMap Q25 = -0.87
−1.5
−1.0
−0.5
0.0
0.5
Chronos score (more negative = stronger dependency)

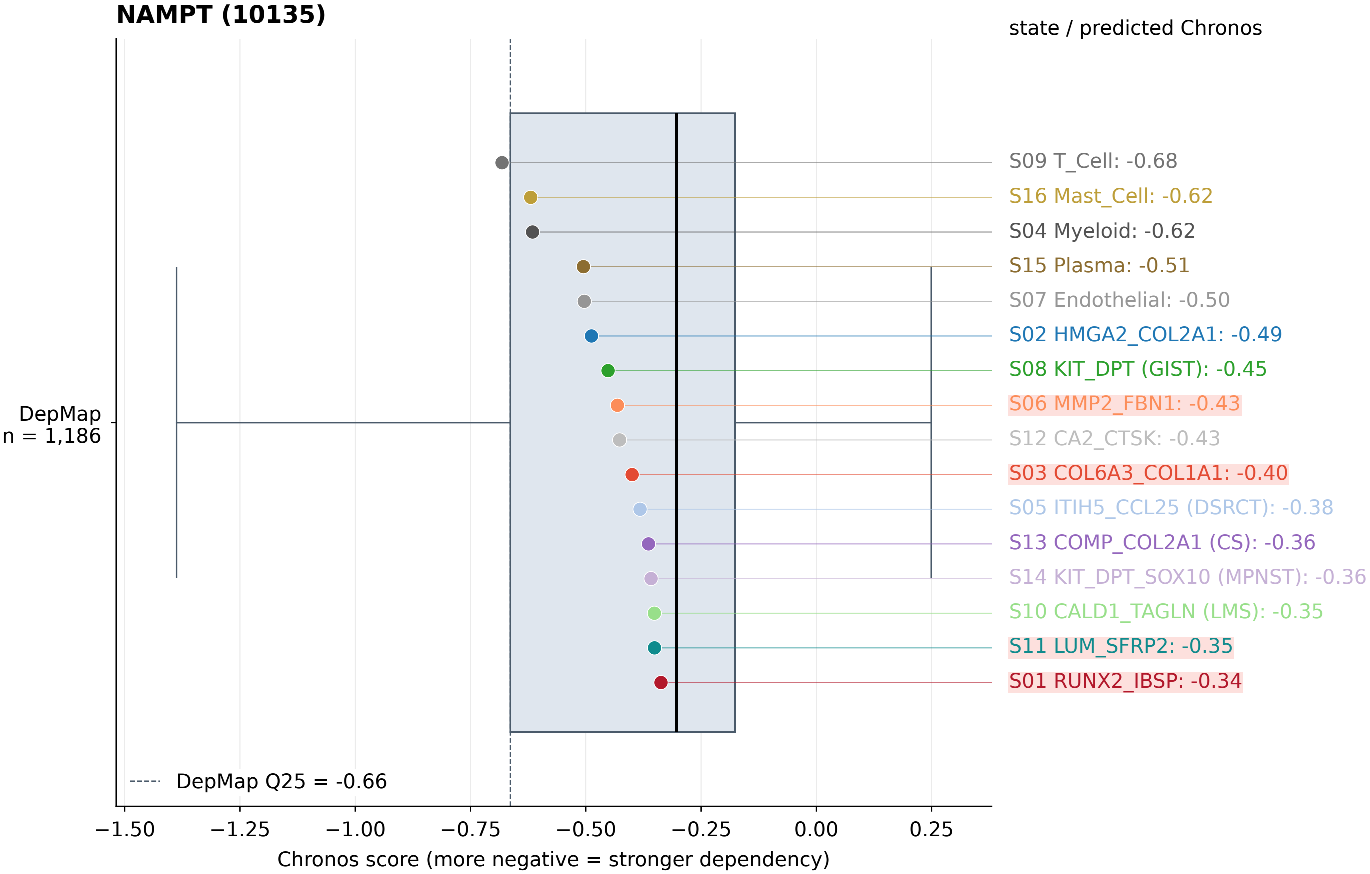

NAMPT (10135)
state / predicted Chronos
S09 T_Cell: -0.68
S16 Mast_Cell: -0.62
S04 Myeloid: -0.62
S15 Plasma: -0.51
S07 Endothelial: -0.50
S02 HMGA2_COL2A1: -0.49
S08 KIT_DPT (GIST): -0.45
S06 MMP2_FBN1: -0.43
S12 CA2_CTSK: -0.43
S03 COL6A3_COL1A1: -0.40
S05 ITIH5_CCL25 (DSRCT): -0.38
S13 COMP_COL2A1 (CS): -0.36
S14 KIT_DPT_SOX10 (MPNST): -0.36
S10 CALD1_TAGLN (LMS): -0.35
S11 LUM_SFRP2: -0.35
S01 RUNX2_IBSP: -0.34
DepMap
n = 1,186
DepMap Q25 = -0.66
−1.50 −1.25 −1.00 −0.75 −0.50 −0.25 0.00 0.25
Chronos score (more negative = stronger dependency)

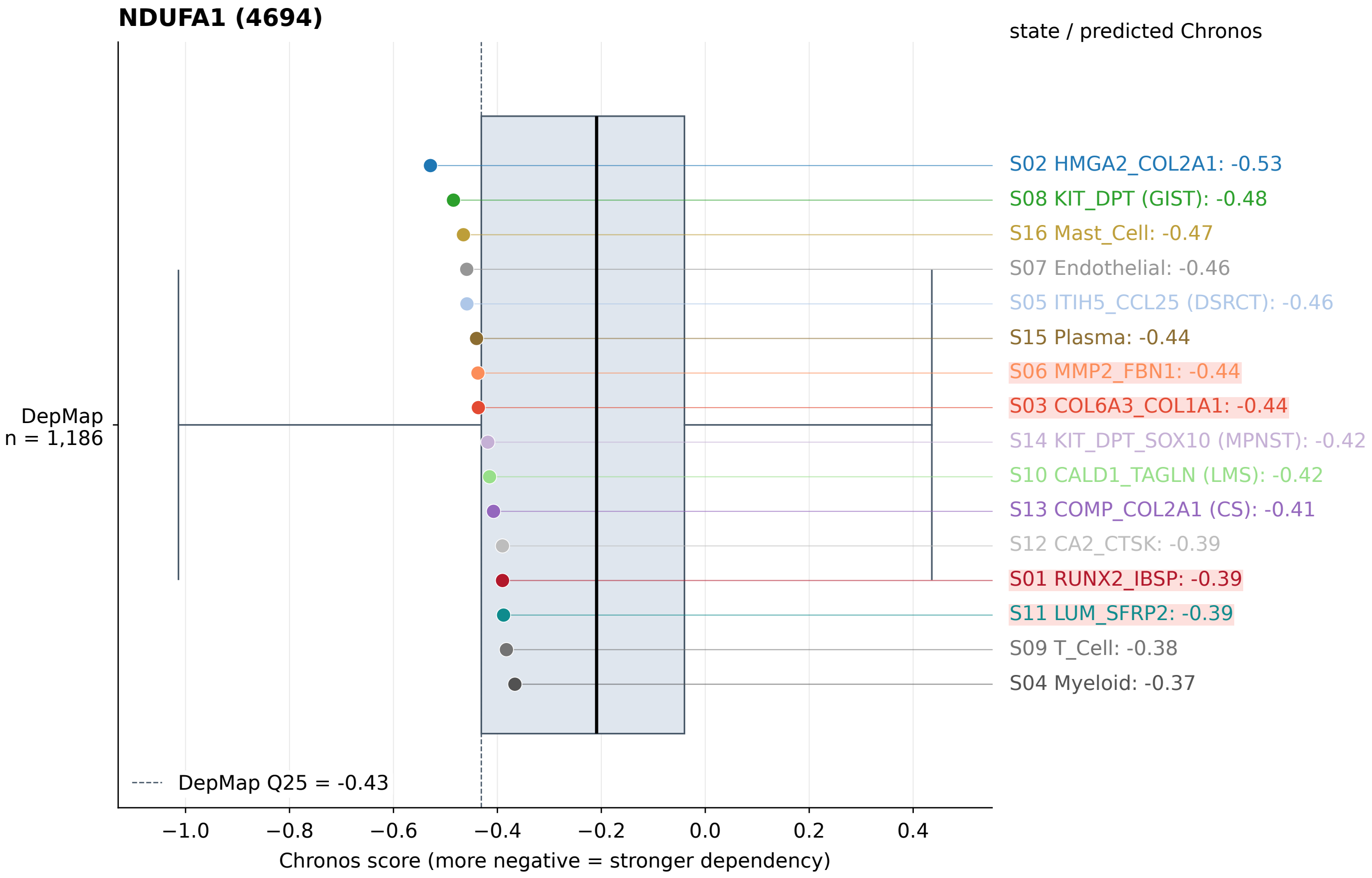

NDUFA1 (4694)
state / predicted Chronos
S02 HMGA2_COL2A1: -0.53
S08 KIT_DPT (GIST): -0.48
S16 Mast_Cell: -0.47
S07 Endothelial: -0.46
S05 ITIH5_CCL25 (DSRCT): -0.46
S15 Plasma: -0.44
S06 MMP2_FBN1: -0.44
S03 COL6A3_COL1A1: -0.44
S14 KIT_DPT_SOX10 (MPNST): -0.42
S10 CALD1_TAGLN (LMS): -0.42
S13 COMP_COL2A1 (CS): -0.41
S12 CA2_CTSK: -0.39
S01 RUNX2_IBSP: -0.39
S11 LUM_SFRP2: -0.39
S09 T_Cell: -0.38
S04 Myeloid: -0.37
DepMap
n = 1,186
DepMap Q25 = -0.43
−1.0
−0.8
−0.6
−0.4
−0.2
0.0
0.2
0.4
Chronos score (more negative = stronger dependency)

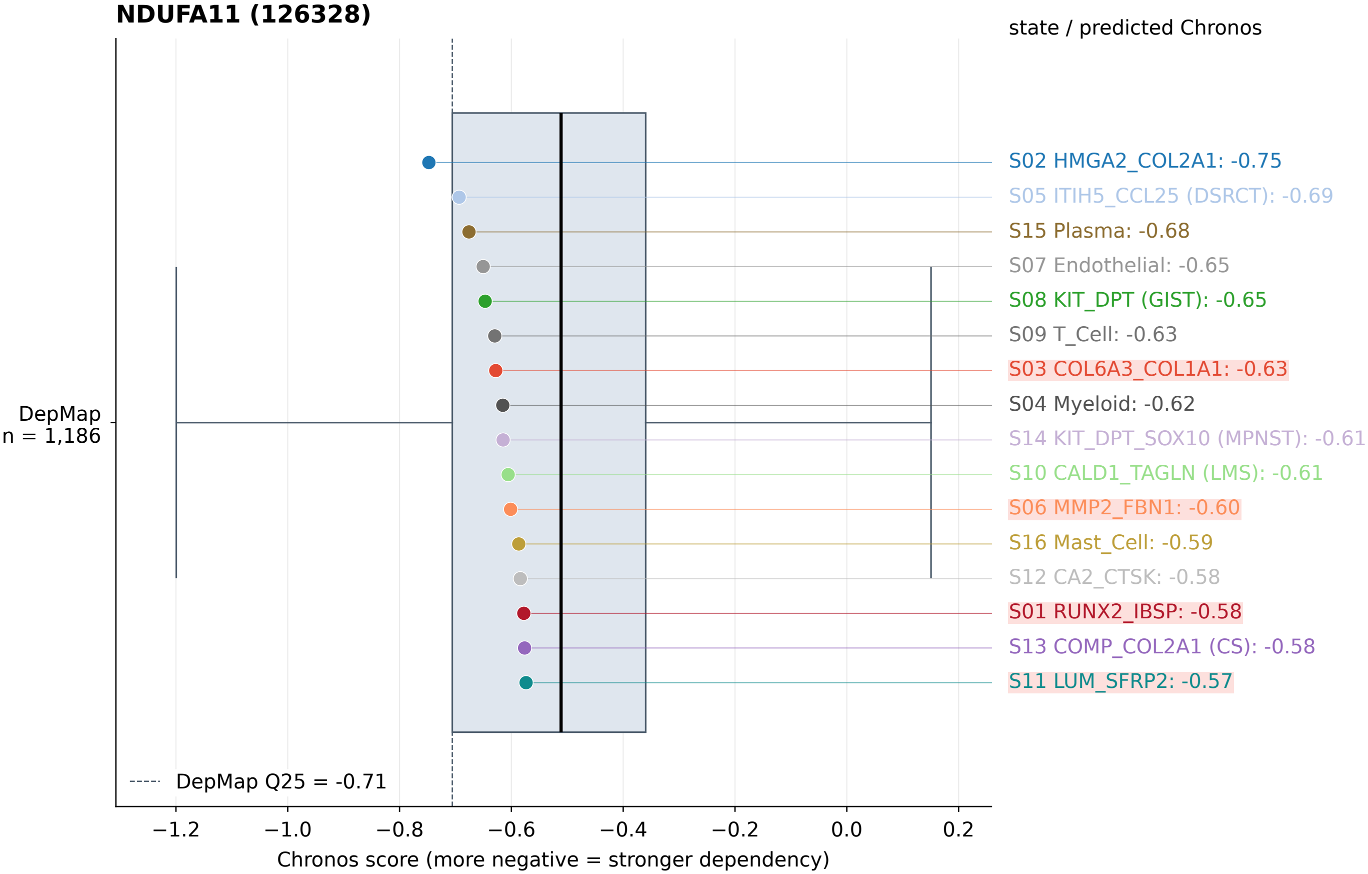

NDUFA11 (126328)
state / predicted Chronos
S02 HMGA2_COL2A1: -0.75
S05 ITIH5_CCL25 (DSRCT): -0.69
S15 Plasma: -0.68
S07 Endothelial: -0.65
S08 KIT_DPT (GIST): -0.65
S09 T_Cell: -0.63
S03 COL6A3_COL1A1: -0.63
S04 Myeloid: -0.62
S14 KIT_DPT_SOX10 (MPNST): -0.61
S10 CALD1_TAGLN (LMS): -0.61
S06 MMP2_FBN1: -0.60
S16 Mast_Cell: -0.59
S12 CA2_CTSK: -0.58
S01 RUNX2_IBSP: -0.58
S13 COMP_COL2A1 (CS): -0.58
S11 LUM_SFRP2: -0.57
DepMap
n = 1,186
DepMap Q25 = -0.71
−1.2 −1.0 −0.8 −0.6 −0.4 −0.2 0.0 0.2
Chronos score (more negative = stronger dependency)

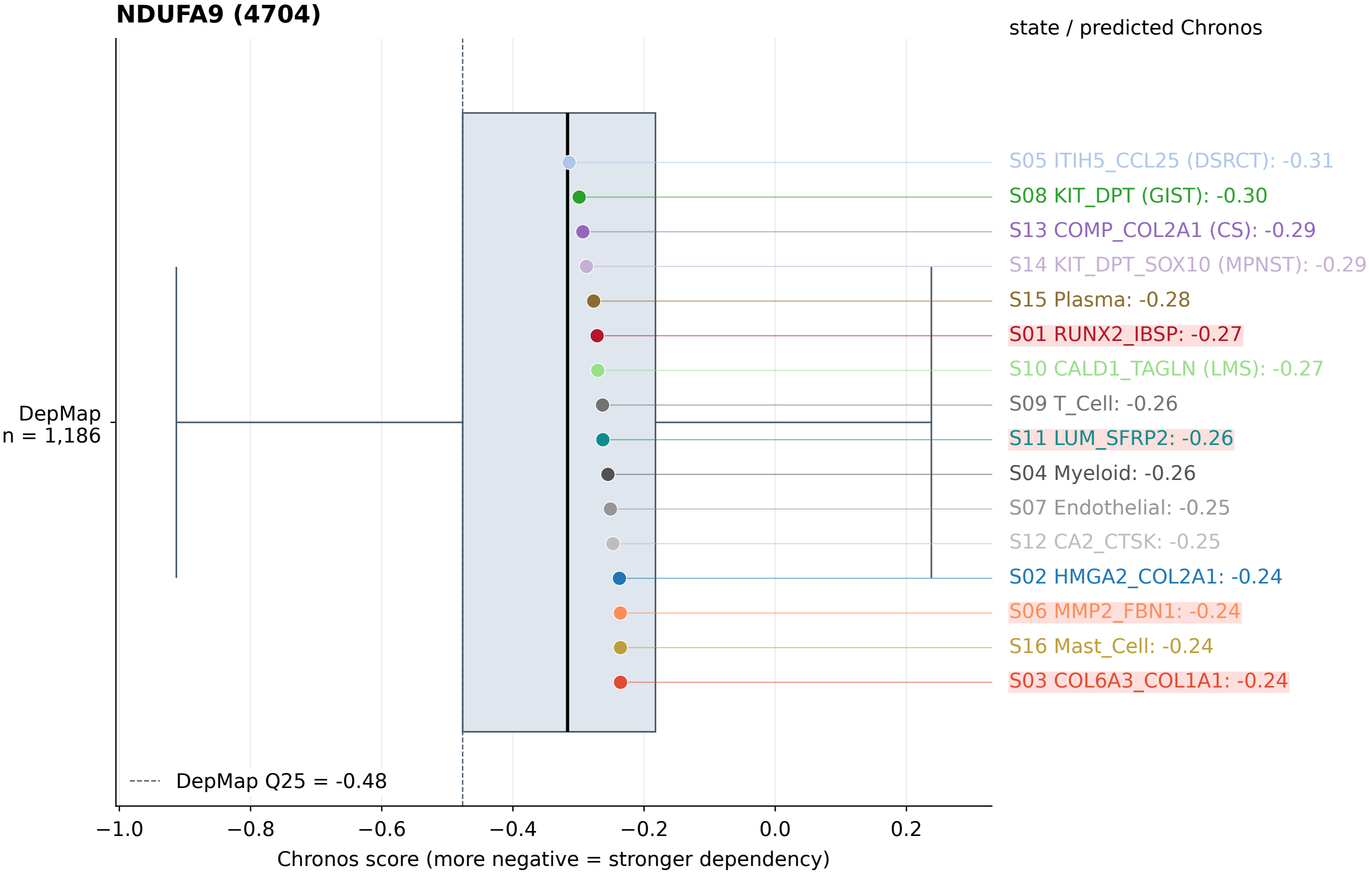

NDUFA9 (4704)
state / predicted Chronos
S05 ITIH5_CCL25 (DSRCT): -0.31
S08 KIT_DPT (GIST): -0.30
S13 COMP_COL2A1 (CS): -0.29
S14 KIT_DPT_SOX10 (MPNST): -0.29
S15 Plasma: -0.28
S01 RUNX2_IBSP: -0.27
S10 CALD1_TAGLN (LMS): -0.27
S09 T_Cell: -0.26
S11 LUM_SFRP2: -0.26
S04 Myeloid: -0.26
S07 Endothelial: -0.25
S12 CA2_CTSK: -0.25
S02 HMGA2_COL2A1: -0.24
S06 MMP2_FBN1: -0.24
S16 Mast_Cell: -0.24
S03 COL6A3_COL1A1: -0.24
DepMap
n = 1,186
DepMap Q25 = -0.48
−1.0 −0.8 −0.6 −0.4 −0.2 0.0 0.2
Chronos score (more negative = stronger dependency)

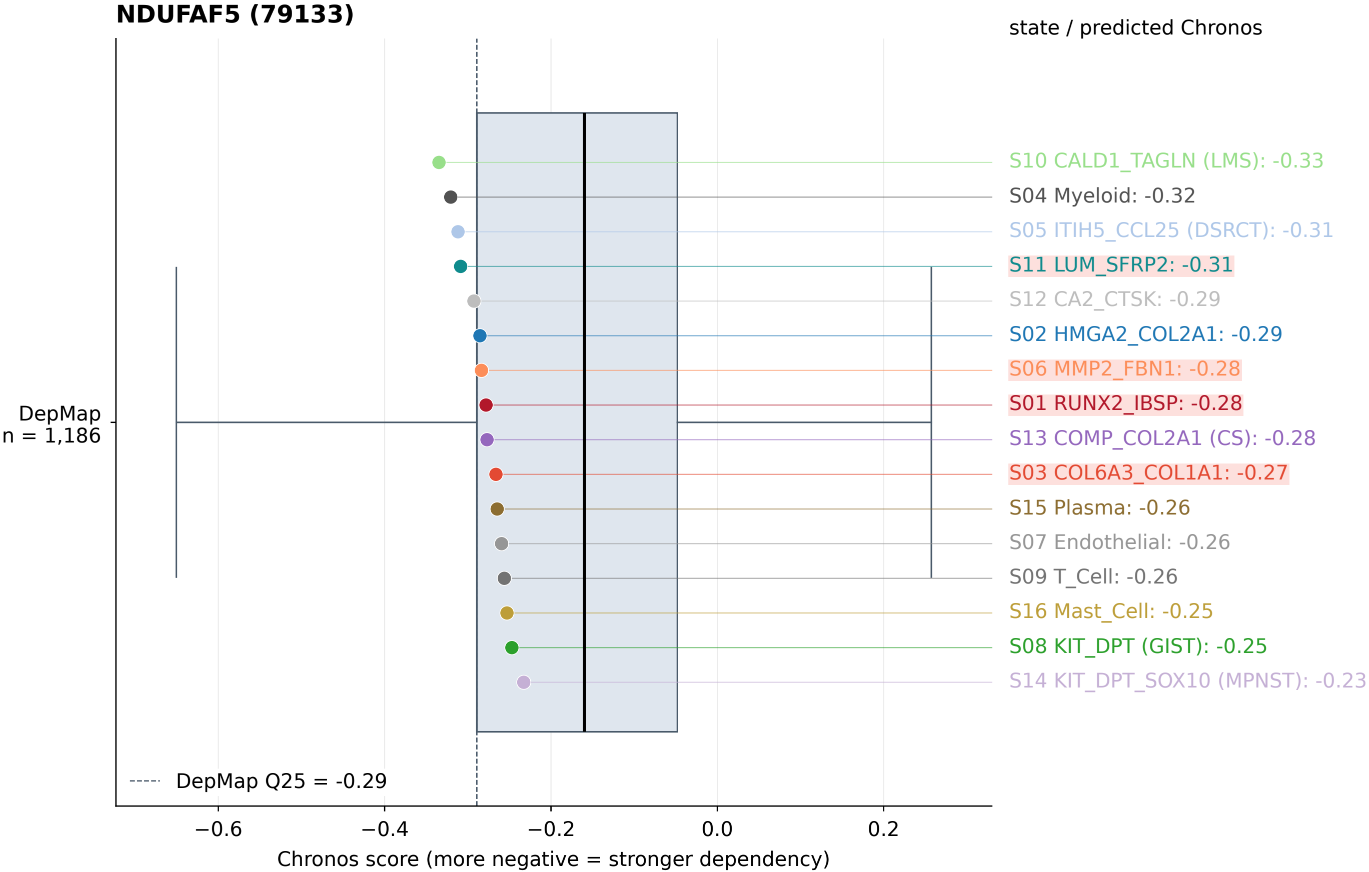

NDUFAF5 (79133)
state / predicted Chronos
S10 CALD1_TAGLN (LMS): -0.33
S04 Myeloid: -0.32
S05 ITIH5_CCL25 (DSRCT): -0.31
S11 LUM_SFRP2: -0.31
S12 CA2_CTSK: -0.29
S02 HMGA2_COL2A1: -0.29
S06 MMP2_FBN1: -0.28
S01 RUNX2_IBSP: -0.28
S13 COMP_COL2A1 (CS): -0.28
S03 COL6A3_COL1A1: -0.27
S15 Plasma: -0.26
S07 Endothelial: -0.26
S09 T_Cell: -0.26
S16 Mast_Cell: -0.25
S08 KIT_DPT (GIST): -0.25
S14 KIT_DPT_SOX10 (MPNST): -0.23
DepMap
n = 1,186
DepMap Q25 = -0.29
−0.6
−0.4
−0.2
0.0
0.2
Chronos score (more negative = stronger dependency)

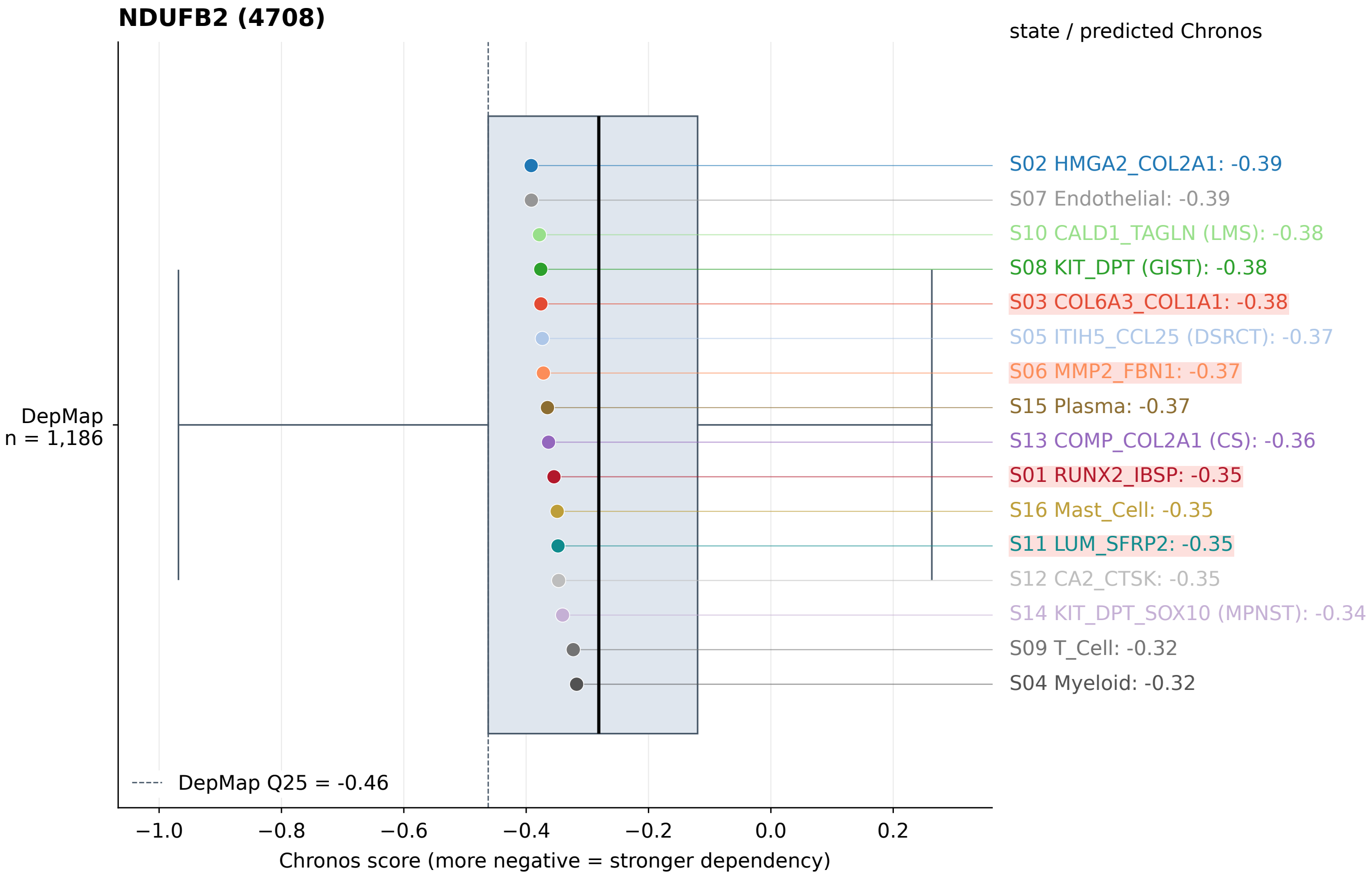

NDUFB2 (4708)
state / predicted Chronos
S02 HMGA2_COL2A1: -0.39
S07 Endothelial: -0.39
S10 CALD1_TAGLN (LMS): -0.38
S08 KIT_DPT (GIST): -0.38
S03 COL6A3_COL1A1: -0.38
S05 ITIH5_CCL25 (DSRCT): -0.37
S06 MMP2_FBN1: -0.37
S15 Plasma: -0.37
S13 COMP_COL2A1 (CS): -0.36
S01 RUNX2_IBSP: -0.35
S16 Mast_Cell: -0.35
S11 LUM_SFRP2: -0.35
S12 CA2_CTSK: -0.35
S14 KIT_DPT_SOX10 (MPNST): -0.34
S09 T_Cell: -0.32
S04 Myeloid: -0.32
DepMap
n = 1,186
DepMap Q25 = -0.46
−1.0 −0.8 −0.6 −0.4 −0.2 0.0 0.2
Chronos score (more negative = stronger dependency)

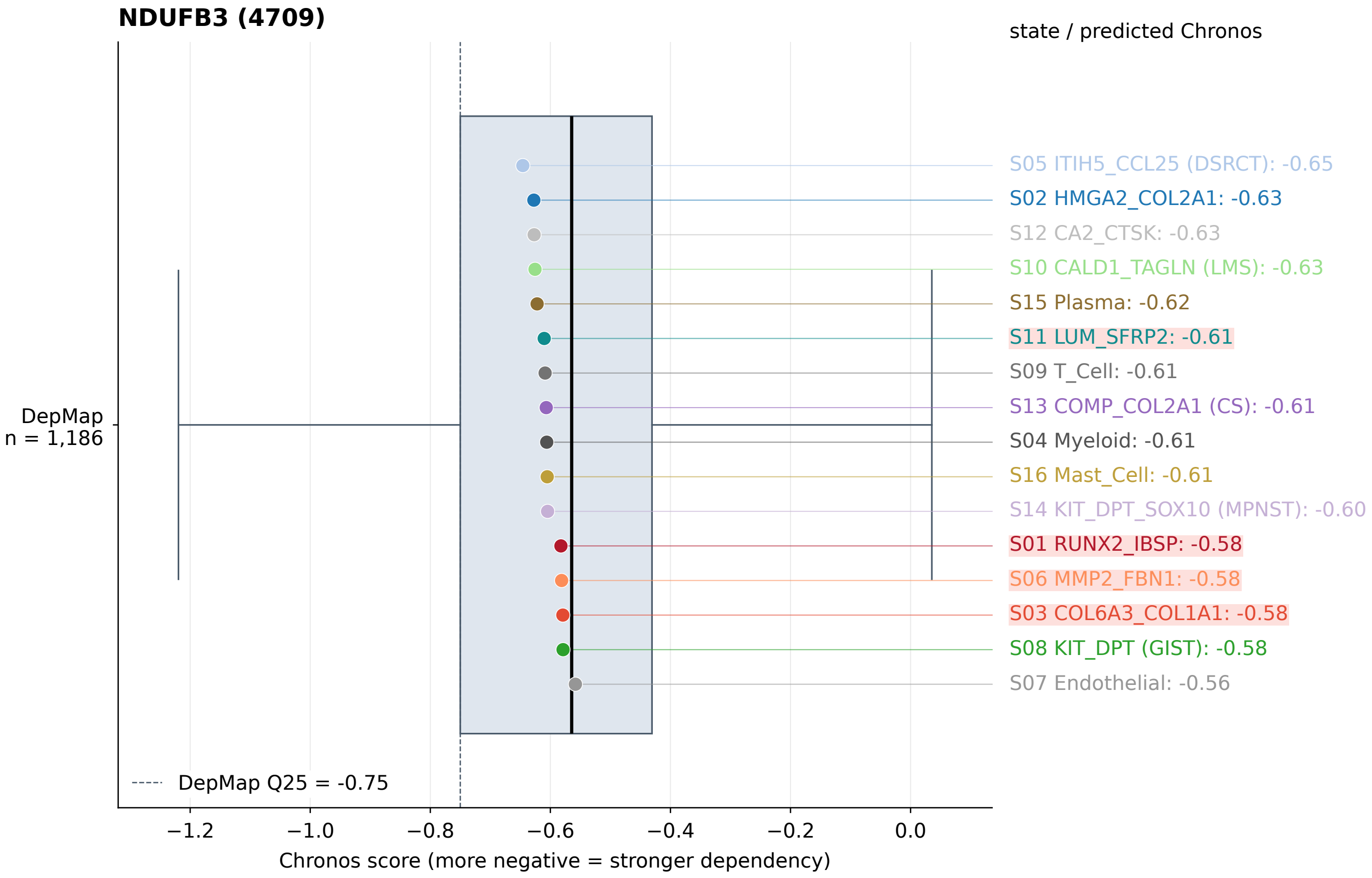

NDUFB3 (4709)
state / predicted Chronos
S05 ITIH5_CCL25 (DSRCT): -0.65
S02 HMGA2_COL2A1: -0.63
S12 CA2_CTSK: -0.63
S10 CALD1_TAGLN (LMS): -0.63
S15 Plasma: -0.62
S11 LUM_SFRP2: -0.61
S09 T_Cell: -0.61
S13 COMP_COL2A1 (CS): -0.61
S04 Myeloid: -0.61
S16 Mast_Cell: -0.61
S14 KIT_DPT_SOX10 (MPNST): -0.60
S01 RUNX2_IBSP: -0.58
S06 MMP2_FBN1: -0.58
S03 COL6A3_COL1A1: -0.58
S08 KIT_DPT (GIST): -0.58
S07 Endothelial: -0.56
DepMap
n = 1,186
DepMap Q25 = -0.75
−1.2 −1.0 −0.8 −0.6 −0.4 −0.2 0.0
Chronos score (more negative = stronger dependency)

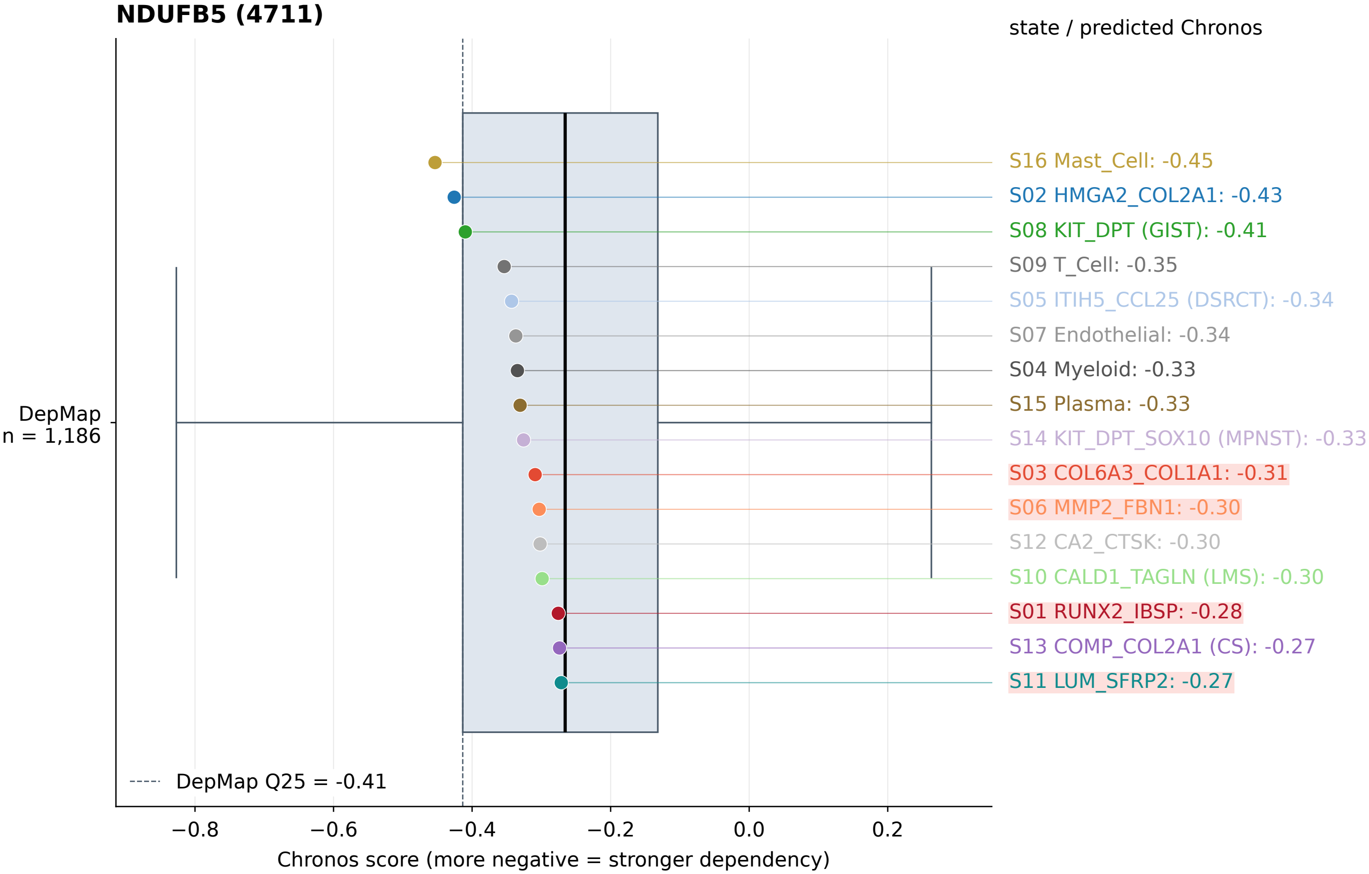

NDUFB5 (4711)
state / predicted Chronos
S16 Mast_Cell: -0.45
S02 HMGA2_COL2A1: -0.43
S08 KIT_DPT (GIST): -0.41
S09 T_Cell: -0.35
S05 ITIH5_CCL25 (DSRCT): -0.34
S07 Endothelial: -0.34
S04 Myeloid: -0.33
S15 Plasma: -0.33
S14 KIT_DPT_SOX10 (MPNST): -0.33
S03 COL6A3_COL1A1: -0.31
S06 MMP2_FBN1: -0.30
S12 CA2_CTSK: -0.30
S10 CALD1_TAGLN (LMS): -0.30
S01 RUNX2_IBSP: -0.28
S13 COMP_COL2A1 (CS): -0.27
S11 LUM_SFRP2: -0.27
DepMap
n = 1,186
DepMap Q25 = -0.41
−0.8
−0.6
−0.4
−0.2
0.0
0.2
Chronos score (more negative = stronger dependency)

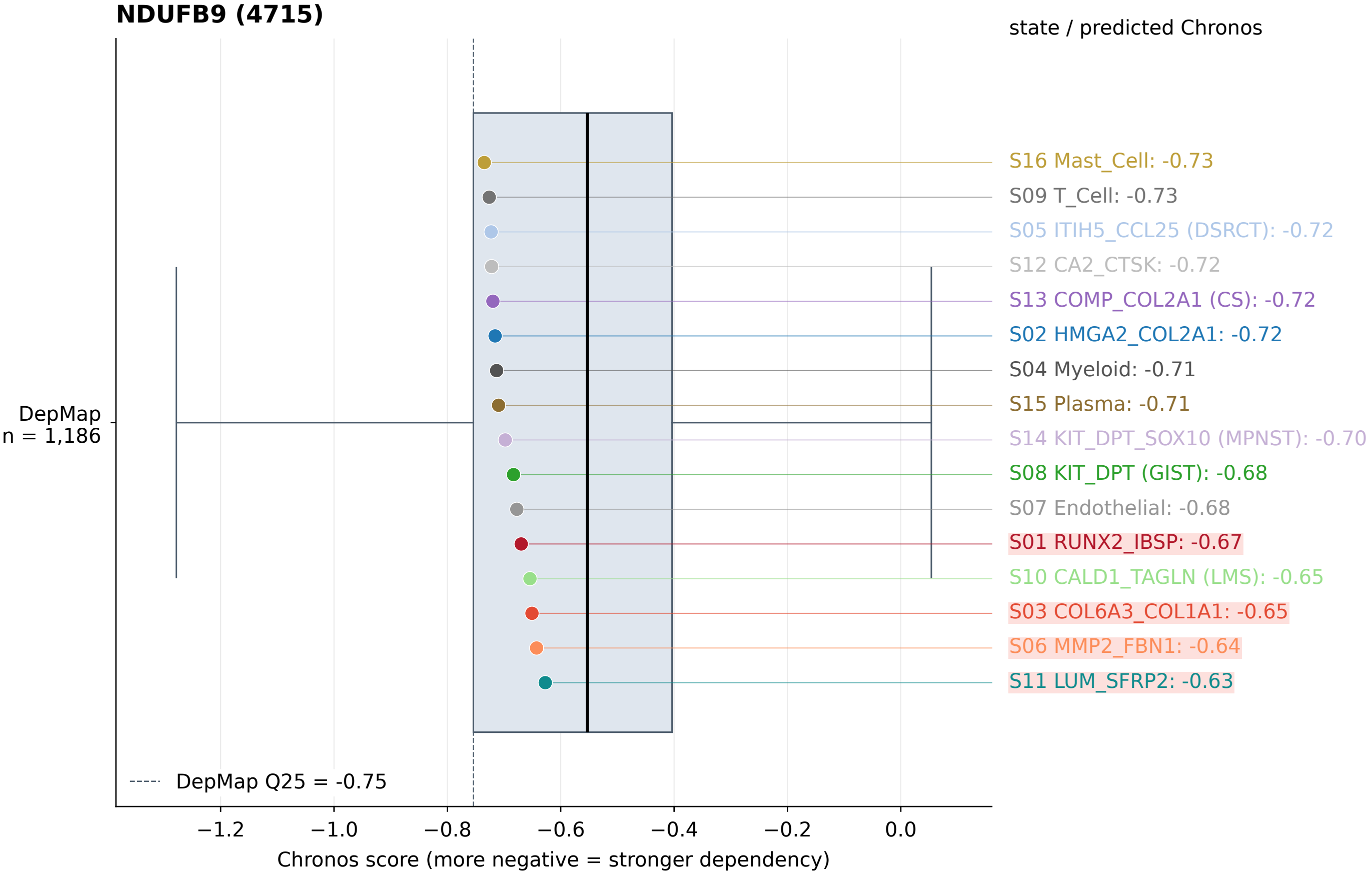

NDUFB9 (4715)
state / predicted Chronos
S16 Mast_Cell: -0.73
S09 T_Cell: -0.73
S05 ITIH5_CCL25 (DSRCT): -0.72
S12 CA2_CTSK: -0.72
S13 COMP_COL2A1 (CS): -0.72
S02 HMGA2_COL2A1: -0.72
S04 Myeloid: -0.71
S15 Plasma: -0.71
S14 KIT_DPT_SOX10 (MPNST): -0.70
S08 KIT_DPT (GIST): -0.68
S07 Endothelial: -0.68
S01 RUNX2_IBSP: -0.67
S10 CALD1_TAGLN (LMS): -0.65
S03 COL6A3_COL1A1: -0.65
S06 MMP2_FBN1: -0.64
S11 LUM_SFRP2: -0.63
DepMap
n = 1,186
DepMap Q25 = -0.75
−1.2 −1.0 −0.8 −0.6 −0.4 −0.2 0.0
Chronos score (more negative = stronger dependency)

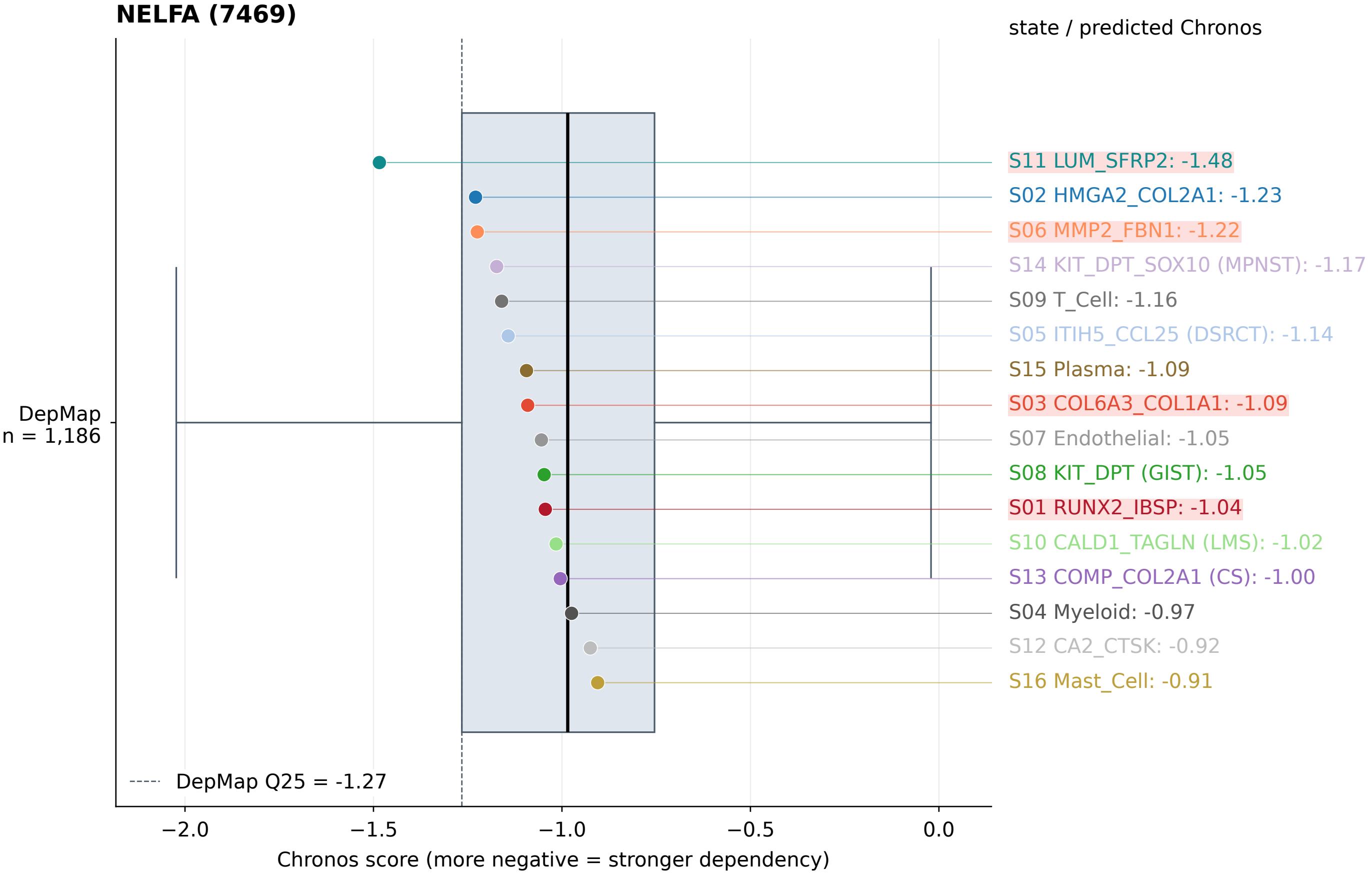

NELFA (7469)
state / predicted Chronos
S11 LUM_SFRP2: -1.48
S02 HMGA2_COL2A1: -1.23
S06 MMP2_FBN1: -1.22
S14 KIT_DPT_SOX10 (MPNST): -1.17
S09 T_Cell: -1.16
S05 ITIH5_CCL25 (DSRCT): -1.14
S15 Plasma: -1.09
S03 COL6A3_COL1A1: -1.09
S07 Endothelial: -1.05
S08 KIT_DPT (GIST): -1.05
S01 RUNX2_IBSP: -1.04
S10 CALD1_TAGLN (LMS): -1.02
S13 COMP_COL2A1 (CS): -1.00
S04 Myeloid: -0.97
S12 CA2_CTSK: -0.92
S16 Mast_Cell: -0.91
DepMap
n = 1,186
DepMap Q25 = -1.27
−2.0
−1.5
−1.0
−0.5
0.0
Chronos score (more negative = stronger dependency)

### NFE2L2 (4780)

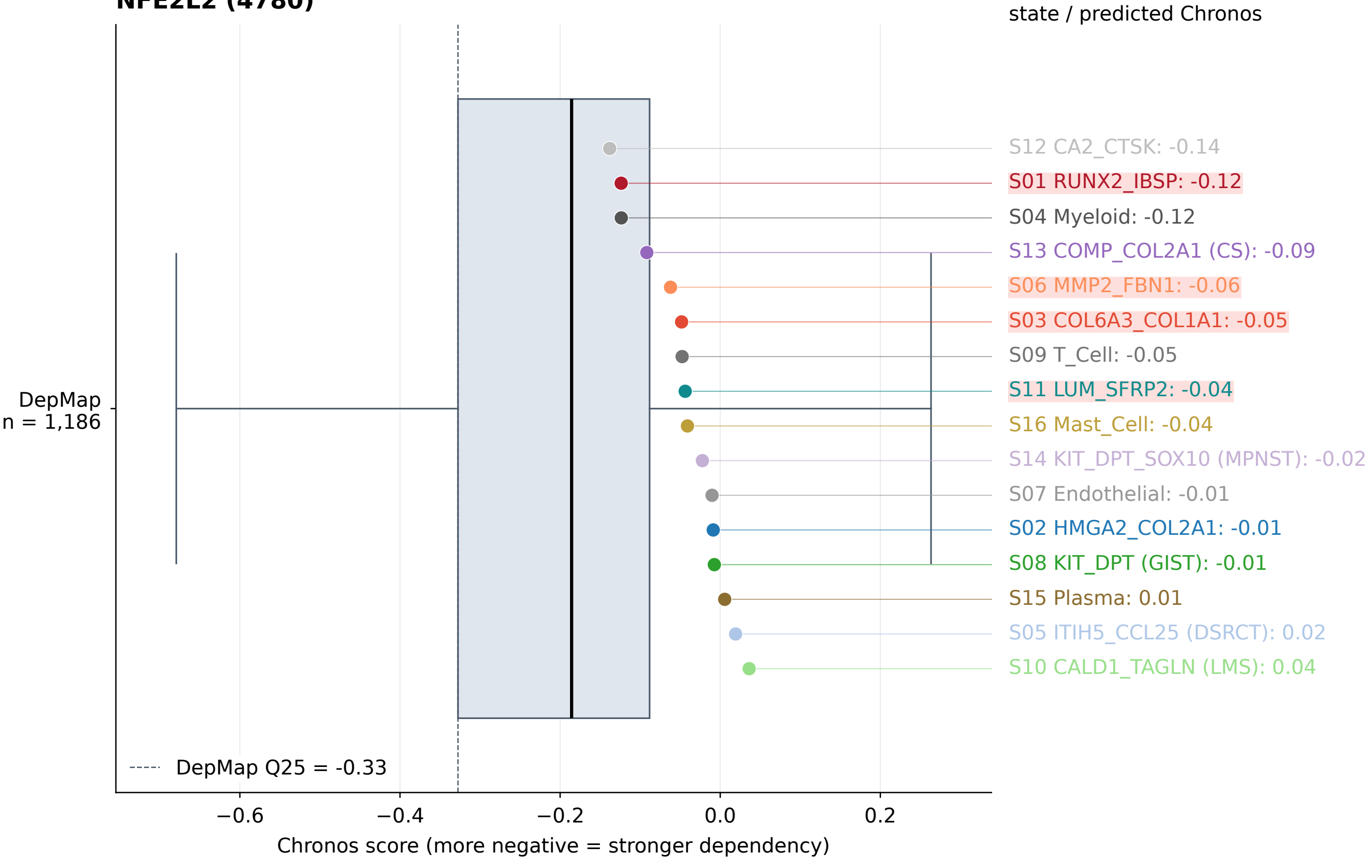

state / predicted Chronos
S12 CA2_CTSK: -0.14
S01 RUNX2_IBSP: -0.12
S04 Myeloid: -0.12
S13 COMP_COL2A1 (CS): -0.09
S06 MMP2_FBN1: -0.06
S03 COL6A3_COL1A1: -0.05
S09 T_Cell: -0.05
S11 LUM_SFRP2: -0.04
S16 Mast_Cell: -0.04
S14 KIT_DPT_SOX10 (MPNST): -0.02
S07 Endothelial: -0.01
S02 HMGA2_COL2A1: -0.01
S08 KIT_DPT (GIST): -0.01
S15 Plasma: 0.01
S05 ITIH5_CCL25 (DSRCT): 0.02
S10 CALD1_TAGLN (LMS): 0.04
DepMap
n = 1,186
DepMap Q25 = -0.33
−0.6
−0.4
−0.2
0.0
0.2
Chronos score (more negative = stronger dependency)

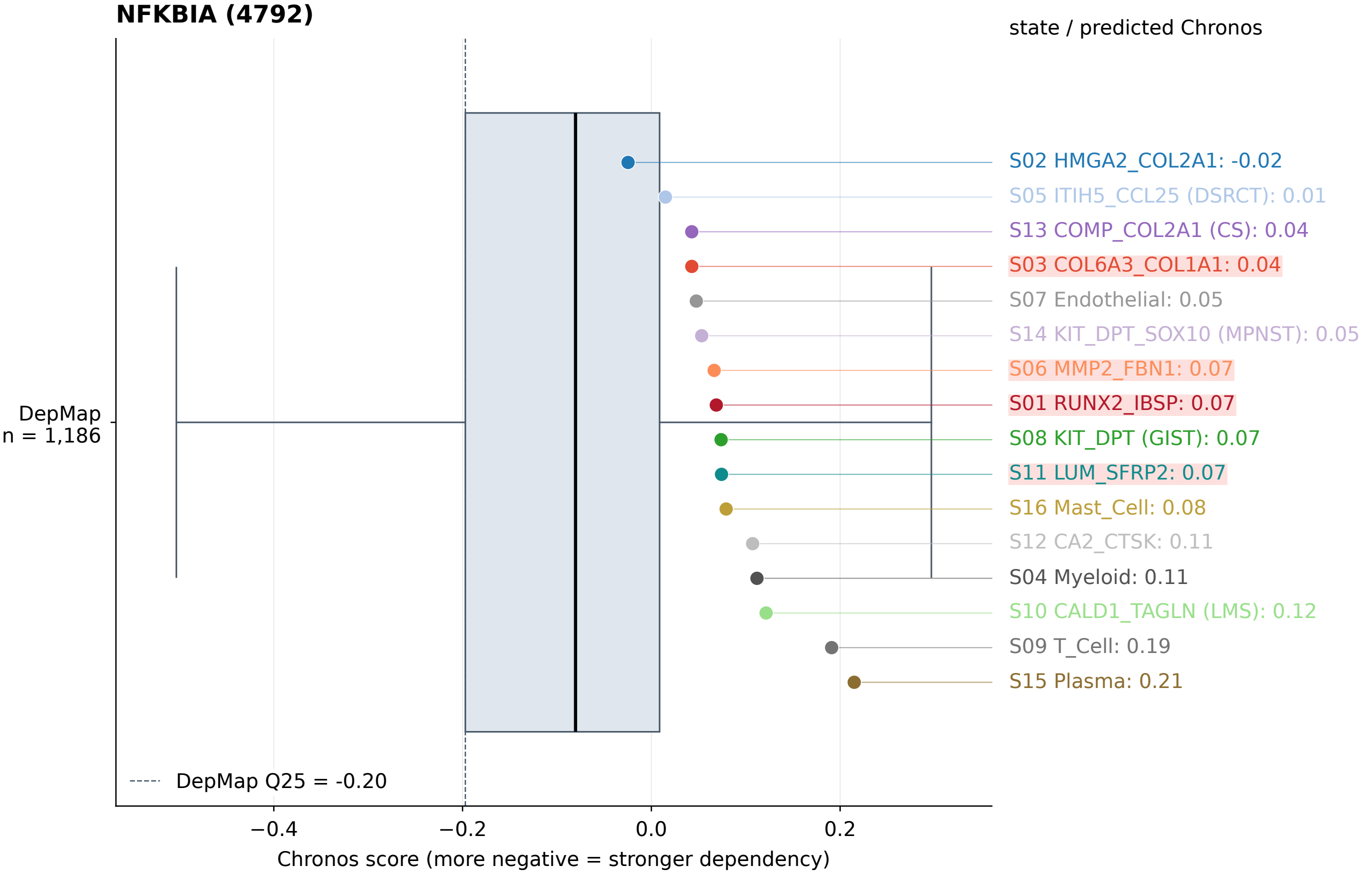

NFKBIA (4792)
state / predicted Chronos
S02 HMGA2_COL2A1: -0.02
S05 ITIH5_CCL25 (DSRCT): 0.01
S13 COMP_COL2A1 (CS): 0.04
S03 COL6A3_COL1A1: 0.04
S07 Endothelial: 0.05
S14 KIT_DPT_SOX10 (MPNST): 0.05
S06 MMP2_FBN1: 0.07
S01 RUNX2_IBSP: 0.07
S08 KIT_DPT (GIST): 0.07
S11 LUM_SFRP2: 0.07
S16 Mast_Cell: 0.08
S12 CA2_CTSK: 0.11
S04 Myeloid: 0.11
S10 CALD1_TAGLN (LMS): 0.12
S09 T_Cell: 0.19
S15 Plasma: 0.21
DepMap
n = 1,186
DepMap Q25 = -0.20
−0.4
−0.2
0.0
0.2
Chronos score (more negative = stronger dependency)

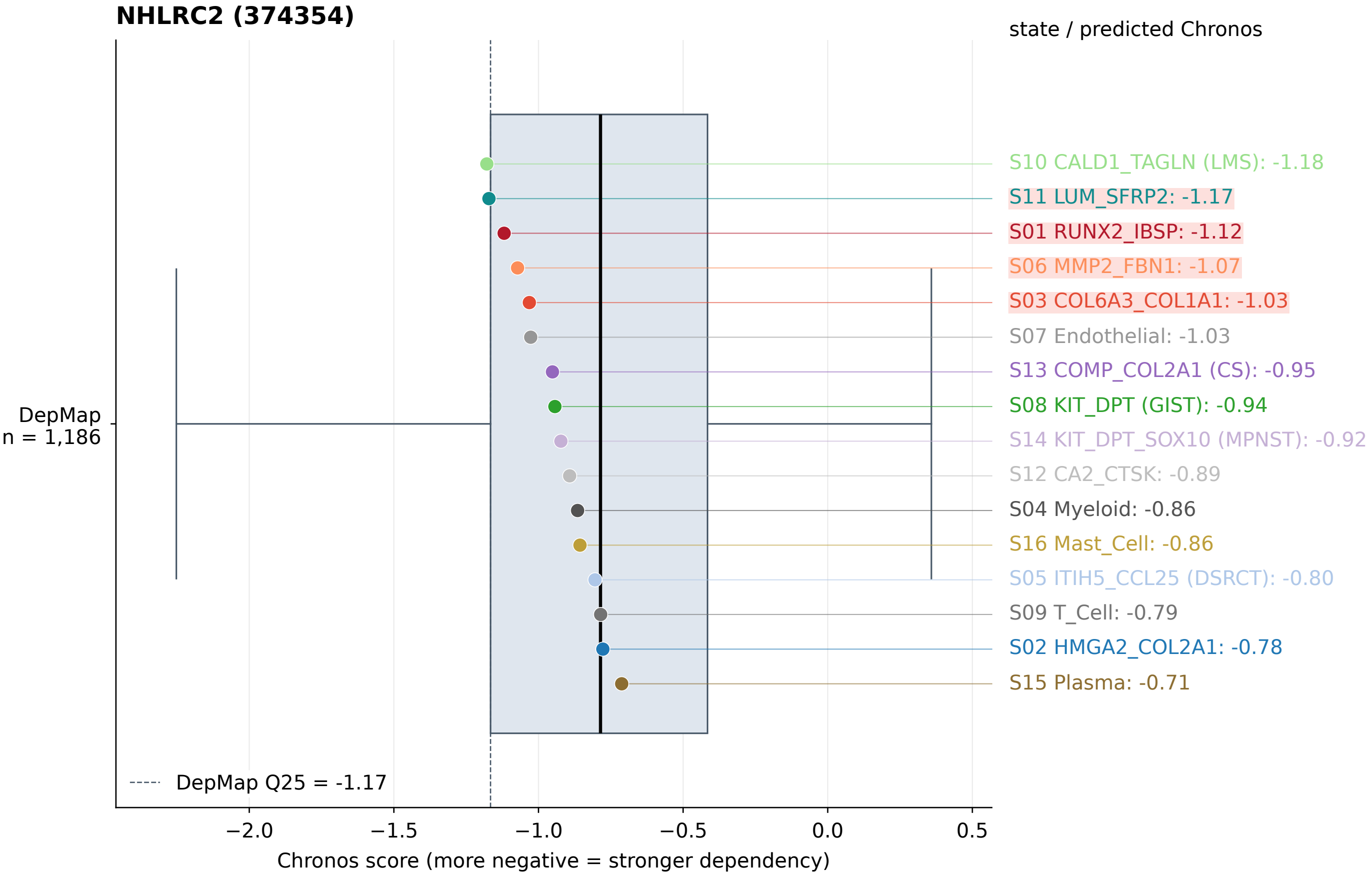

NHLRC2 (374354)
state / predicted Chronos
S10 CALD1_TAGLN (LMS): -1.18
S11 LUM_SFRP2: -1.17
S01 RUNX2_IBSP: -1.12
S06 MMP2_FBN1: -1.07
S03 COL6A3_COL1A1: -1.03
S07 Endothelial: -1.03
S13 COMP_COL2A1 (CS): -0.95
S08 KIT_DPT (GIST): -0.94
S14 KIT_DPT_SOX10 (MPNST): -0.92
S12 CA2_CTSK: -0.89
S04 Myeloid: -0.86
S16 Mast_Cell: -0.86
S05 ITIH5_CCL25 (DSRCT): -0.80
S09 T_Cell: -0.79
S02 HMGA2_COL2A1: -0.78
S15 Plasma: -0.71
DepMap
n = 1,186
DepMap Q25 = -1.17
−2.0
−1.5
−1.0
−0.5
0.0
0.5
Chronos score (more negative = stronger dependency)

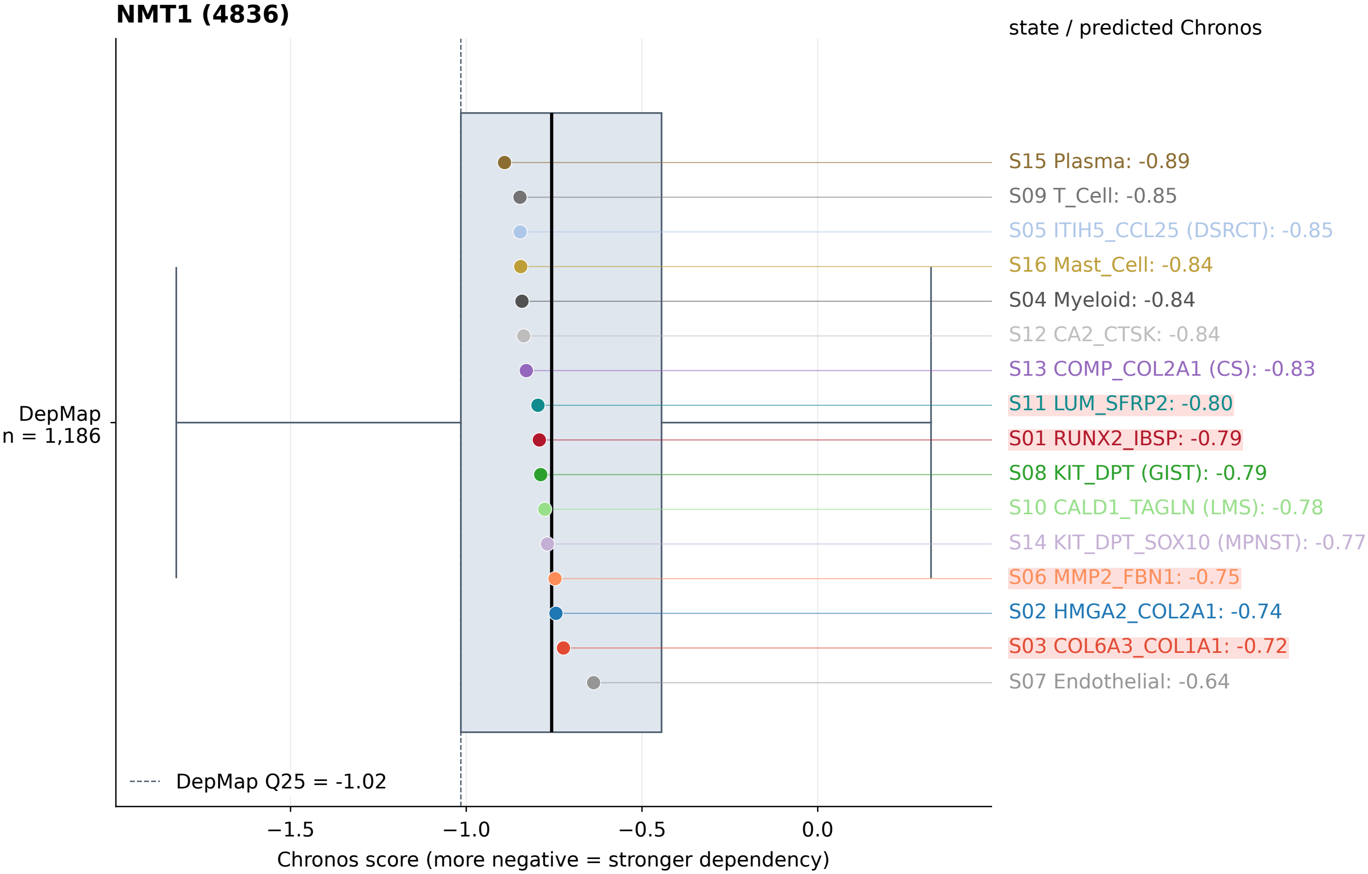

NMT1 (4836)
state / predicted Chronos
S15 Plasma: -0.89
S09 T_Cell: -0.85
S05 ITIH5_CCL25 (DSRCT): -0.85
S16 Mast_Cell: -0.84
S04 Myeloid: -0.84
S12 CA2_CTSK: -0.84
S13 COMP_COL2A1 (CS): -0.83
S11 LUM_SFRP2: -0.80
S01 RUNX2_IBSP: -0.79
S08 KIT_DPT (GIST): -0.79
S10 CALD1_TAGLN (LMS): -0.78
S14 KIT_DPT_SOX10 (MPNST): -0.77
S06 MMP2_FBN1: -0.75
S02 HMGA2_COL2A1: -0.74
S03 COL6A3_COL1A1: -0.72
S07 Endothelial: -0.64
DepMap
n = 1,186
DepMap Q25 = -1.02
−1.5
−1.0
−0.5
0.0
Chronos score (more negative = stronger dependency)

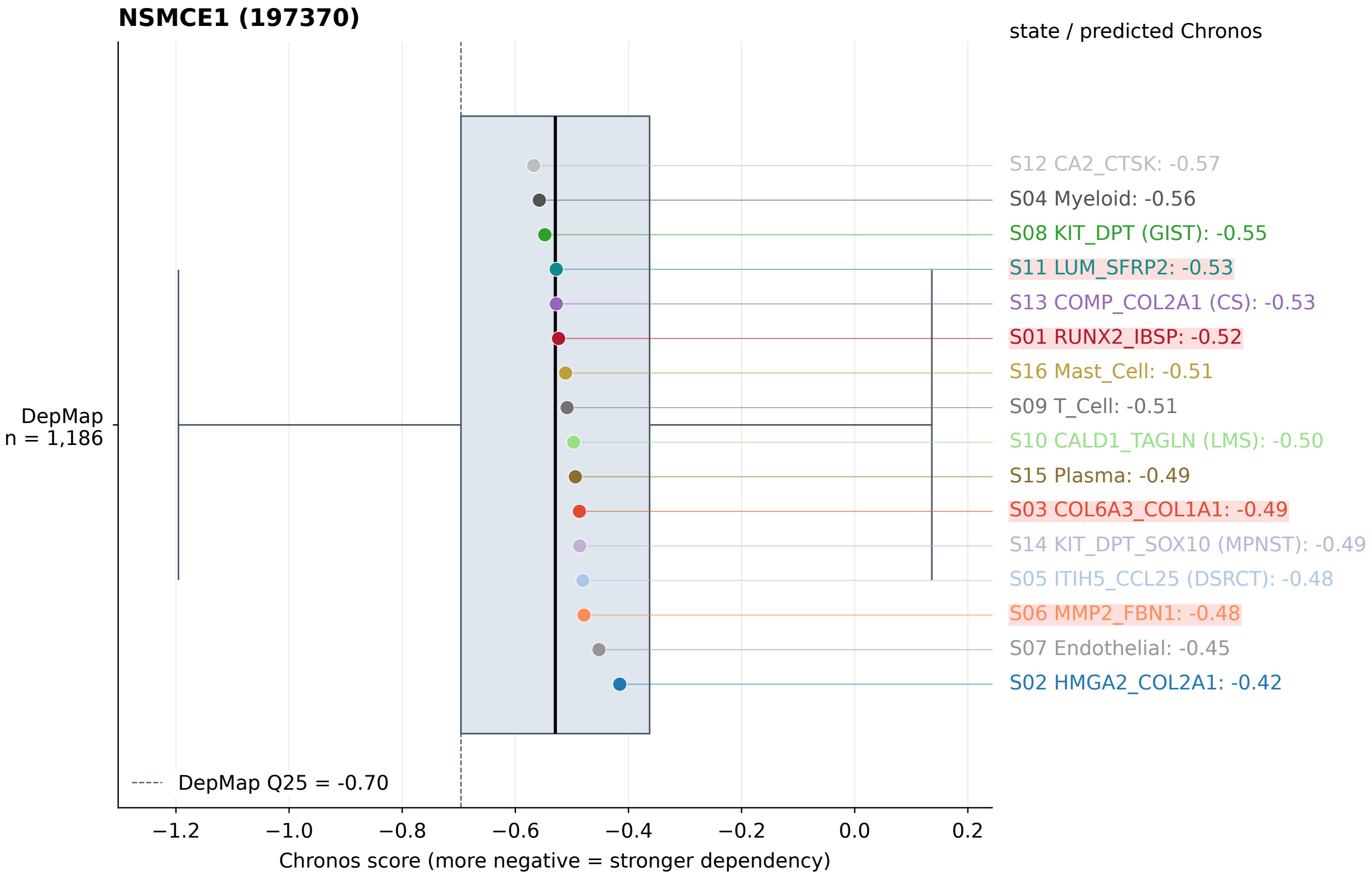

NSMCE1 (197370)
state / predicted Chronos
S12 CA2_CTSK: -0.57
S04 Myeloid: -0.56
S08 KIT_DPT (GIST): -0.55
S11 LUM_SFRP2: -0.53
S13 COMP_COL2A1 (CS): -0.53
S01 RUNX2_IBSP: -0.52
S16 Mast_Cell: -0.51
S09 T_Cell: -0.51
S10 CALD1_TAGLN (LMS): -0.50
S15 Plasma: -0.49
S03 COL6A3_COL1A1: -0.49
S14 KIT_DPT_SOX10 (MPNST): -0.49
S05 ITIH5_CCL25 (DSRCT): -0.48
S06 MMP2_FBN1: -0.48
S07 Endothelial: -0.45
S02 HMGA2_COL2A1: -0.42
DepMap
n = 1,186
DepMap Q25 = -0.70
−1.2 −1.0 −0.8 −0.6 −0.4 −0.2 0.0 0.2
Chronos score (more negative = stronger dependency)

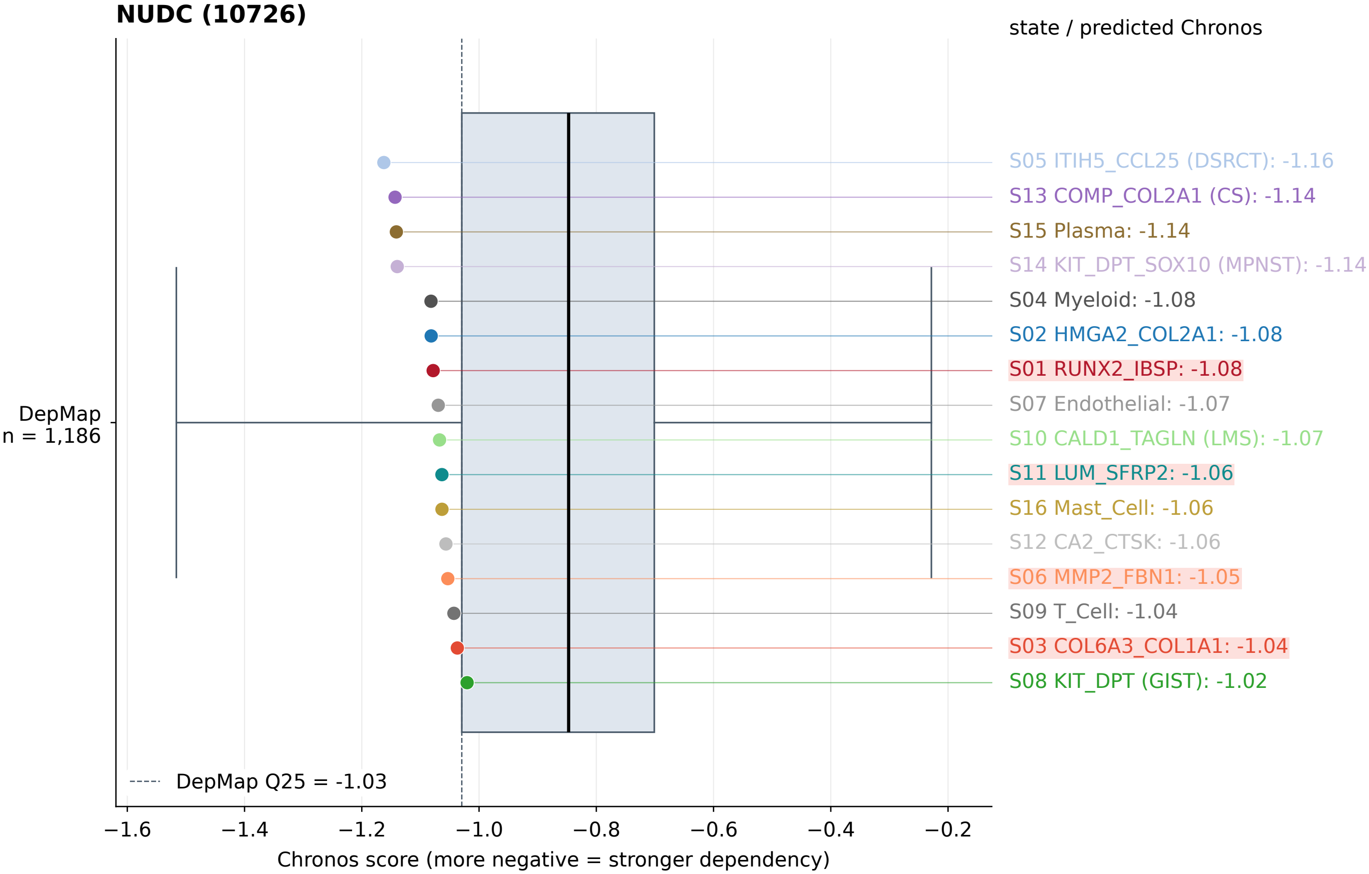

NUDC (10726)
state / predicted Chronos
S05 ITIH5_CCL25 (DSRCT): -1.16
S13 COMP_COL2A1 (CS): -1.14
S15 Plasma: -1.14
S14 KIT_DPT_SOX10 (MPNST): -1.14
S04 Myeloid: -1.08
S02 HMGA2_COL2A1: -1.08
S01 RUNX2_IBSP: -1.08
S07 Endothelial: -1.07
S10 CALD1_TAGLN (LMS): -1.07
S11 LUM_SFRP2: -1.06
S16 Mast_Cell: -1.06
S12 CA2_CTSK: -1.06
S06 MMP2_FBN1: -1.05
S09 T_Cell: -1.04
S03 COL6A3_COL1A1: -1.04
S08 KIT_DPT (GIST): -1.02
DepMap
n = 1,186
DepMap Q25 = -1.03
−1.6 −1.4 −1.2 −1.0 −0.8 −0.6 −0.4 −0.2
Chronos score (more negative = stronger dependency)

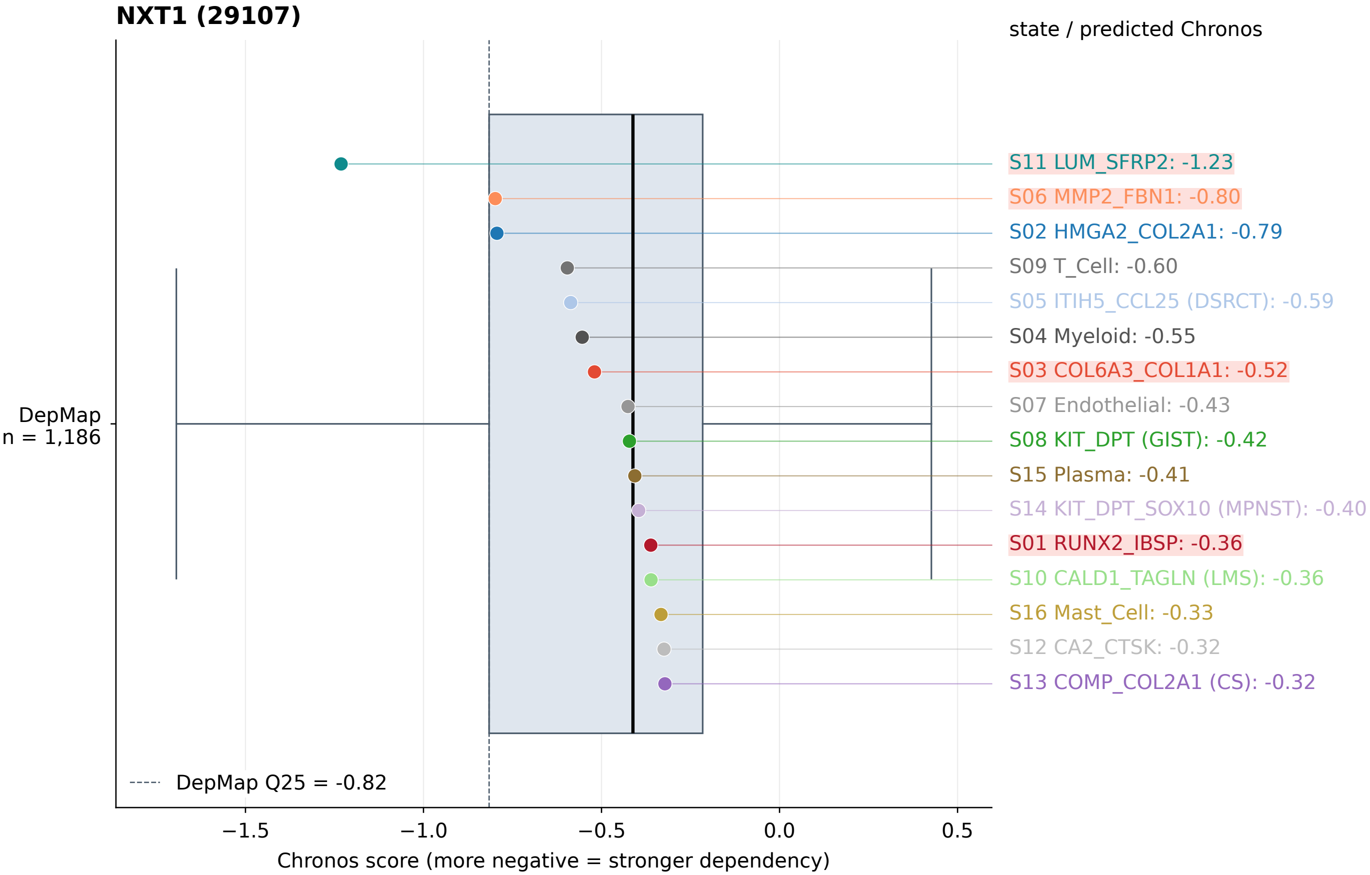

NXT1 (29107)
state / predicted Chronos
S11 LUM_SFRP2: -1.23
S06 MMP2_FBN1: -0.80
S02 HMGA2_COL2A1: -0.79
S09 T_Cell: -0.60
S05 ITIH5_CCL25 (DSRCT): -0.59
S04 Myeloid: -0.55
S03 COL6A3_COL1A1: -0.52
S07 Endothelial: -0.43
S08 KIT_DPT (GIST): -0.42
S15 Plasma: -0.41
S14 KIT_DPT_SOX10 (MPNST): -0.40
S01 RUNX2_IBSP: -0.36
S10 CALD1_TAGLN (LMS): -0.36
S16 Mast_Cell: -0.33
S12 CA2_CTSK: -0.32
S13 COMP_COL2A1 (CS): -0.32
DepMap
n = 1,186
DepMap Q25 = -0.82
−1.5
−1.0
−0.5
0.0
0.5
Chronos score (more negative = stronger dependency)

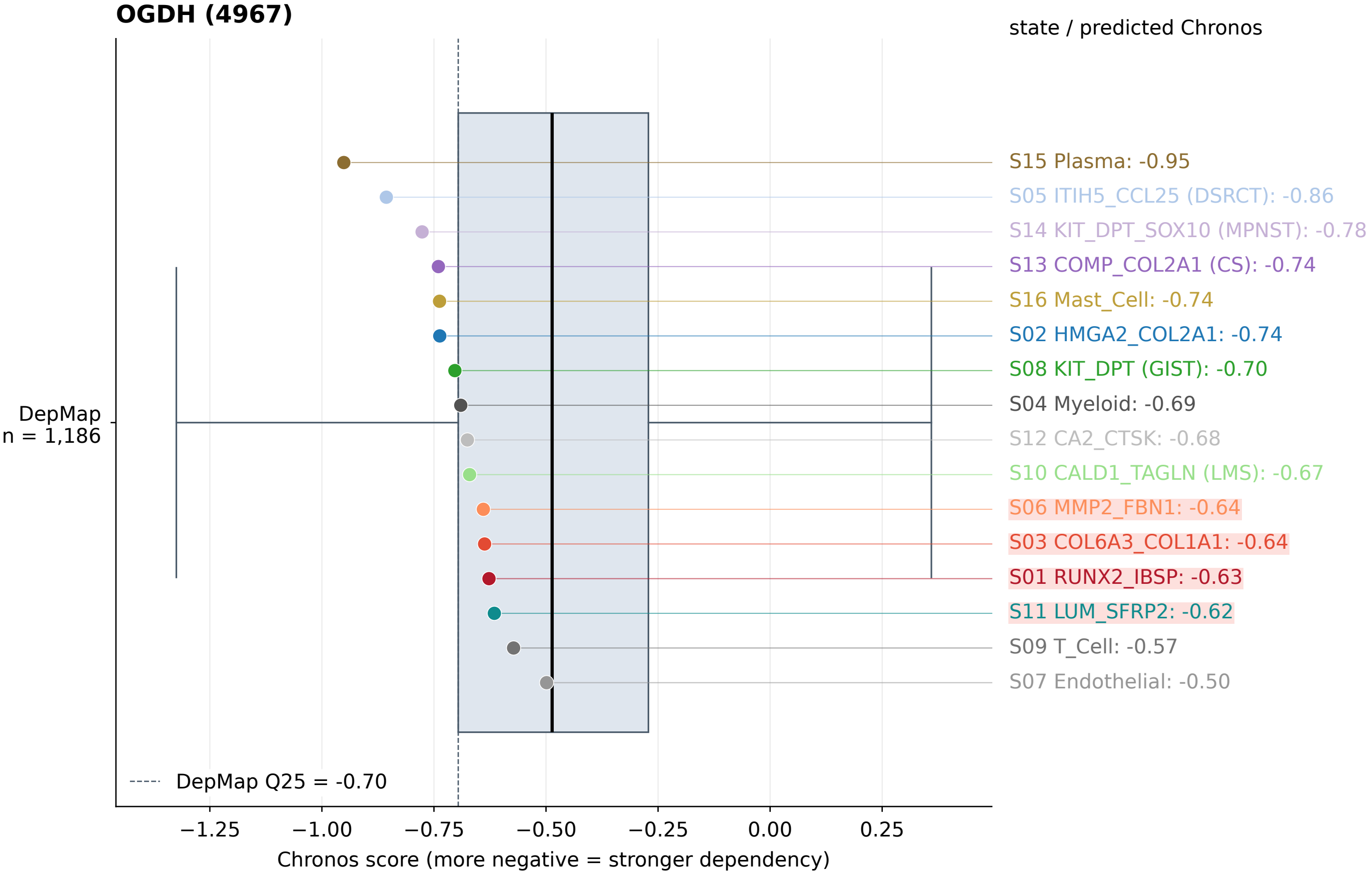

OGDH (4967)
state / predicted Chronos
S15 Plasma: -0.95
S05 ITIH5_CCL25 (DSRCT): -0.86
S14 KIT_DPT_SOX10 (MPNST): -0.78
S13 COMP_COL2A1 (CS): -0.74
S16 Mast_Cell: -0.74
S02 HMGA2_COL2A1: -0.74
S08 KIT_DPT (GIST): -0.70
S04 Myeloid: -0.69
S12 CA2_CTSK: -0.68
S10 CALD1_TAGLN (LMS): -0.67
S06 MMP2_FBN1: -0.64
S03 COL6A3_COL1A1: -0.64
S01 RUNX2_IBSP: -0.63
S11 LUM_SFRP2: -0.62
S09 T_Cell: -0.57
S07 Endothelial: -0.50
DepMap
n = 1,186
DepMap Q25 = -0.70
−1.25
−1.00
−0.75
−0.50
−0.25
0.00
0.25
Chronos score (more negative = stronger dependency)

### PAICS (10606)

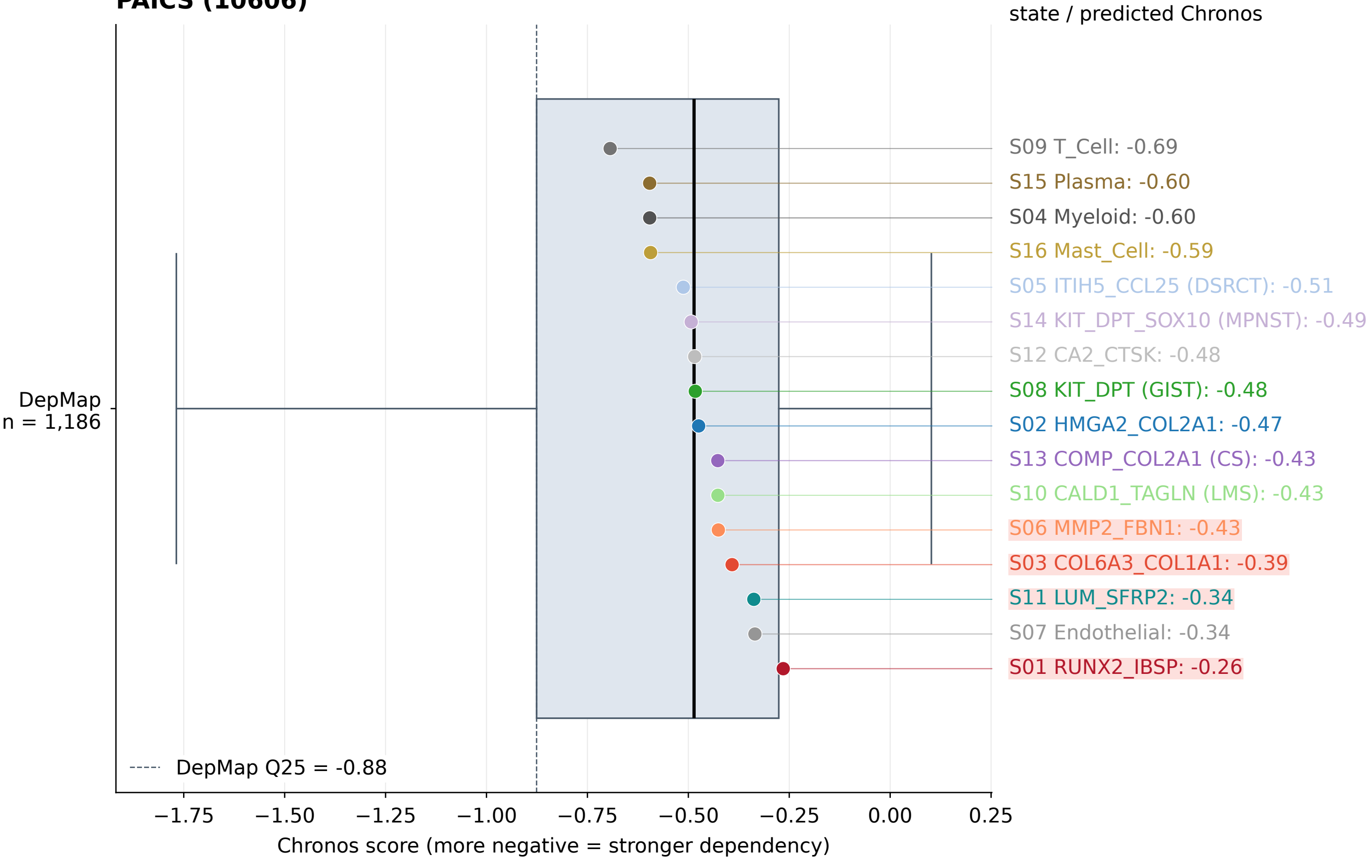

state / predicted Chronos
S09 T_Cell: -0.69
S15 Plasma: -0.60
S04 Myeloid: -0.60
S16 Mast_Cell: -0.59
S05 ITIH5_CCL25 (DSRCT): -0.51
S14 KIT_DPT_SOX10 (MPNST): -0.49
S12 CA2_CTSK: -0.48
S08 KIT_DPT (GIST): -0.48
S02 HMGA2_COL2A1: -0.47
S13 COMP_COL2A1 (CS): -0.43
S10 CALD1_TAGLN (LMS): -0.43
S06 MMP2_FBN1: -0.43
S03 COL6A3_COL1A1: -0.39
S11 LUM_SFRP2: -0.34
S07 Endothelial: -0.34
S01 RUNX2_IBSP: -0.26
DepMap
n = 1,186
DepMap Q25 = -0.88
−1.75 −1.50 −1.25 −1.00 −0.75 −0.50 −0.25 0.00 0.25
Chronos score (more negative = stronger dependency)

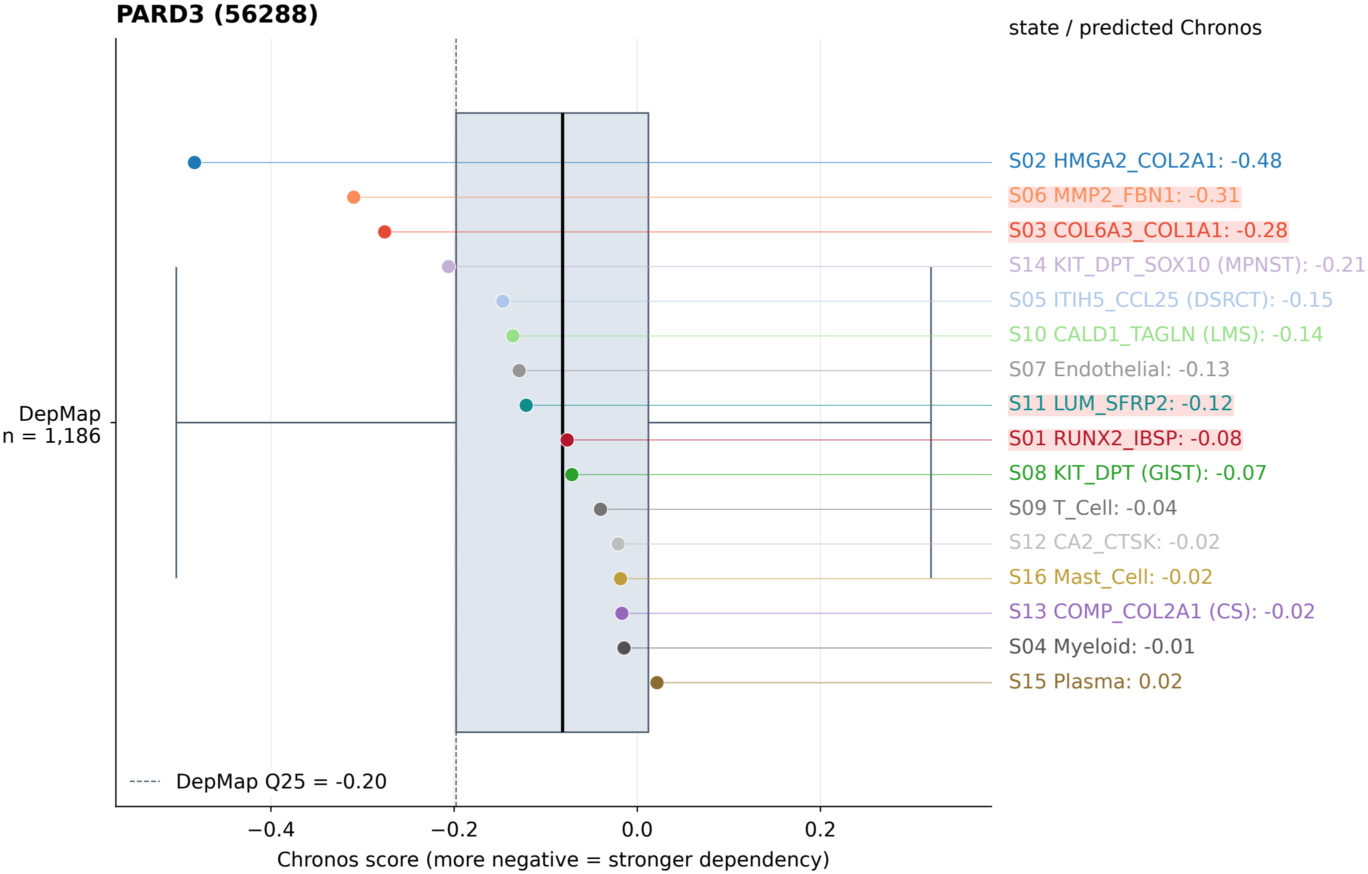

PARD3 (56288)
state / predicted Chronos
S02 HMGA2_COL2A1: -0.48
S06 MMP2_FBN1: -0.31
S03 COL6A3_COL1A1: -0.28
S14 KIT_DPT_SOX10 (MPNST): -0.21
S05 ITIH5_CCL25 (DSRCT): -0.15
S10 CALD1_TAGLN (LMS): -0.14
S07 Endothelial: -0.13
S11 LUM_SFRP2: -0.12
S01 RUNX2_IBSP: -0.08
S08 KIT_DPT (GIST): -0.07
S09 T_Cell: -0.04
S12 CA2_CTSK: -0.02
S16 Mast_Cell: -0.02
S13 COMP_COL2A1 (CS): -0.02
S04 Myeloid: -0.01
S15 Plasma: 0.02
DepMap
n = 1,186
DepMap Q25 = -0.20
−0.4
−0.2
0.0
0.2
Chronos score (more negative = stronger dependency)

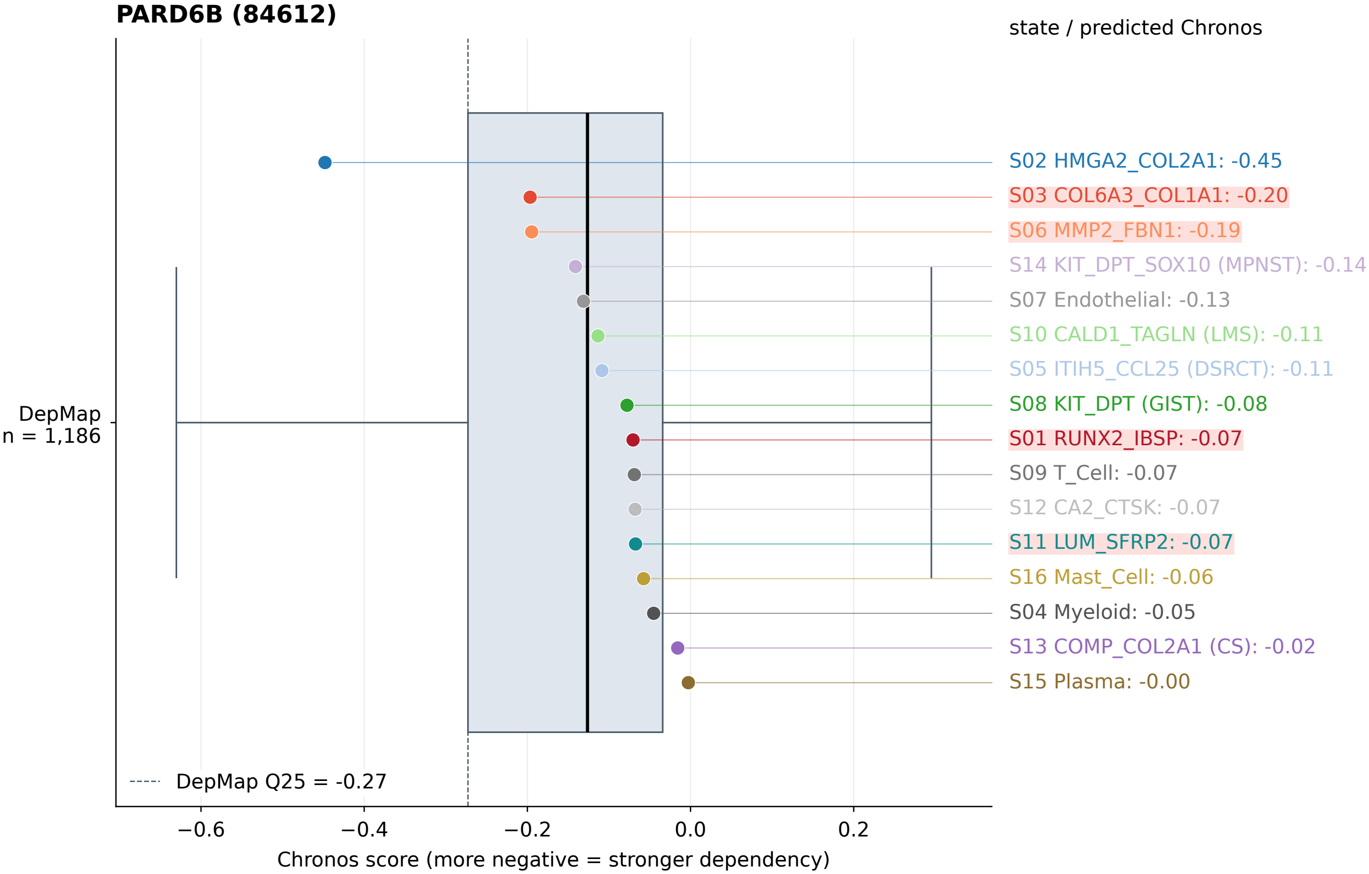

PARD6B (84612)
state / predicted Chronos
S02 HMGA2_COL2A1: -0.45
S03 COL6A3_COL1A1: -0.20
S06 MMP2_FBN1: -0.19
S14 KIT_DPT_SOX10 (MPNST): -0.14
S07 Endothelial: -0.13
S10 CALD1_TAGLN (LMS): -0.11
S05 ITIH5_CCL25 (DSRCT): -0.11
S08 KIT_DPT (GIST): -0.08
S01 RUNX2_IBSP: -0.07
S09 T_Cell: -0.07
S12 CA2_CTSK: -0.07
S11 LUM_SFRP2: -0.07
S16 Mast_Cell: -0.06
S04 Myeloid: -0.05
S13 COMP_COL2A1 (CS): -0.02
S15 Plasma: -0.00
DepMap
n = 1,186
DepMap Q25 = -0.27
−0.6
−0.4
−0.2
0.0
0.2
Chronos score (more negative = stronger dependency)

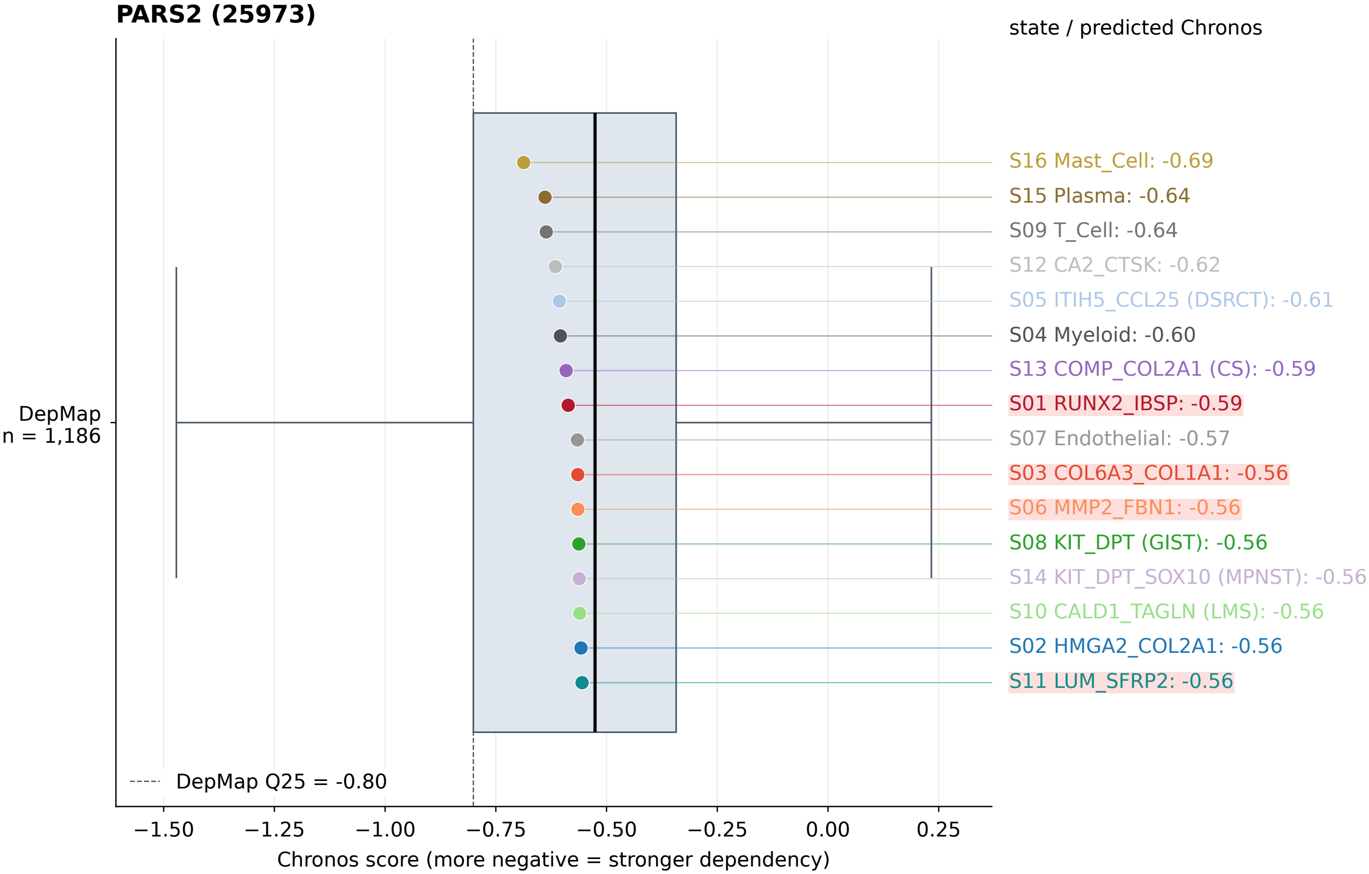

PARS2 (25973)
state / predicted Chronos
S16 Mast_Cell: -0.69
S15 Plasma: -0.64
S09 T_Cell: -0.64
S12 CA2_CTSK: -0.62
S05 ITIH5_CCL25 (DSRCT): -0.61
S04 Myeloid: -0.60
S13 COMP_COL2A1 (CS): -0.59
S01 RUNX2_IBSP: -0.59
S07 Endothelial: -0.57
S03 COL6A3_COL1A1: -0.56
S06 MMP2_FBN1: -0.56
S08 KIT_DPT (GIST): -0.56
S14 KIT_DPT_SOX10 (MPNST): -0.56
S10 CALD1_TAGLN (LMS): -0.56
S02 HMGA2_COL2A1: -0.56
S11 LUM_SFRP2: -0.56
DepMap
n = 1,186
DepMap Q25 = -0.80
−1.50 −1.25 −1.00 −0.75 −0.50 −0.25 0.00 0.25
Chronos score (more negative = stronger dependency)

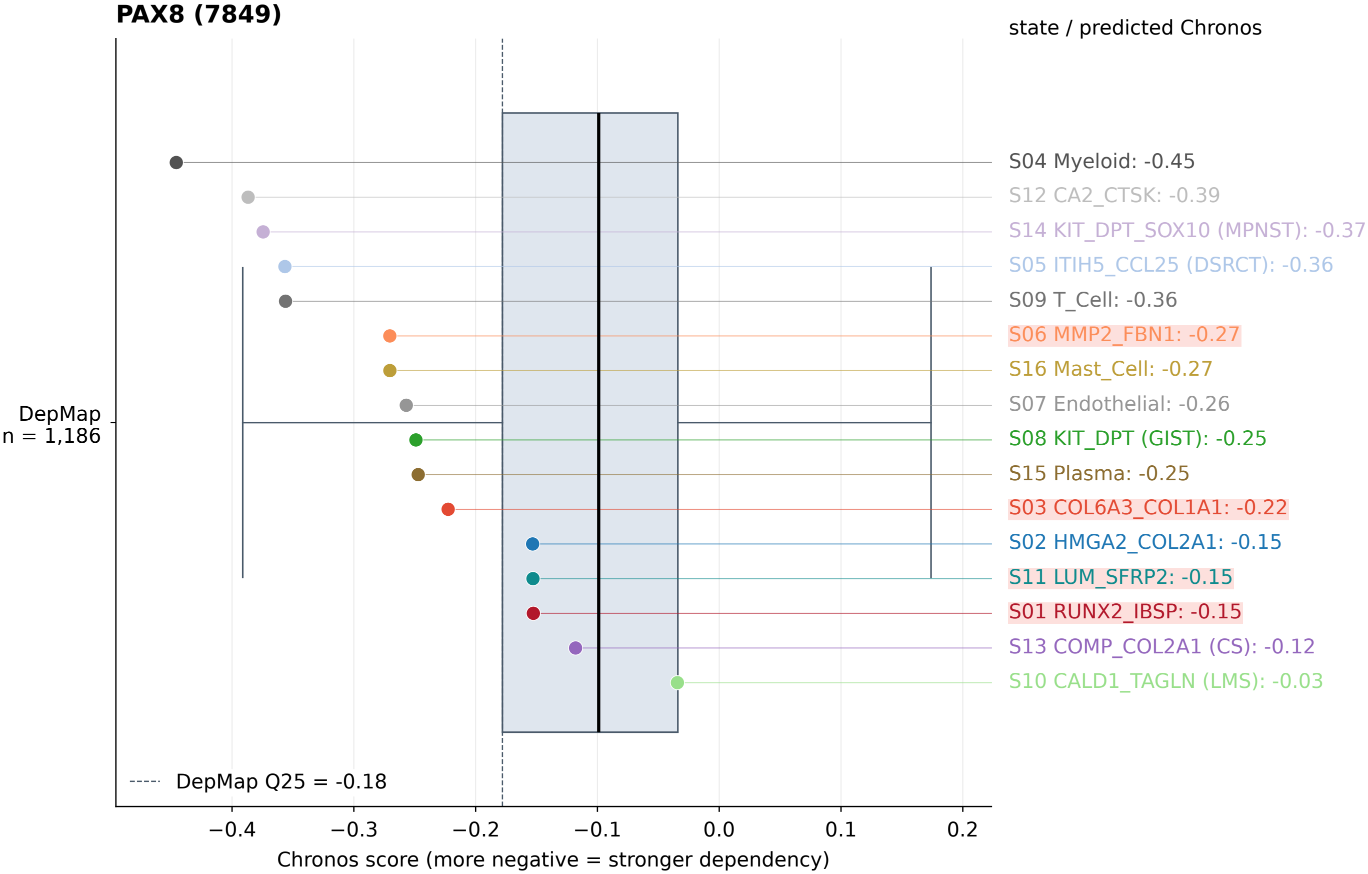

PAX8 (7849)
state / predicted Chronos
S04 Myeloid: -0.45
S12 CA2_CTSK: -0.39
S14 KIT_DPT_SOX10 (MPNST): -0.37
S05 ITIH5_CCL25 (DSRCT): -0.36
S09 T_Cell: -0.36
S06 MMP2_FBN1: -0.27
S16 Mast_Cell: -0.27
S07 Endothelial: -0.26
S08 KIT_DPT (GIST): -0.25
S15 Plasma: -0.25
S03 COL6A3_COL1A1: -0.22
S02 HMGA2_COL2A1: -0.15
S11 LUM_SFRP2: -0.15
S01 RUNX2_IBSP: -0.15
S13 COMP_COL2A1 (CS): -0.12
S10 CALD1_TAGLN (LMS): -0.03
DepMap
n = 1,186
DepMap Q25 = -0.18
−0.4 −0.3 −0.2 −0.1 0.0 0.1 0.2
Chronos score (more negative = stronger dependency)

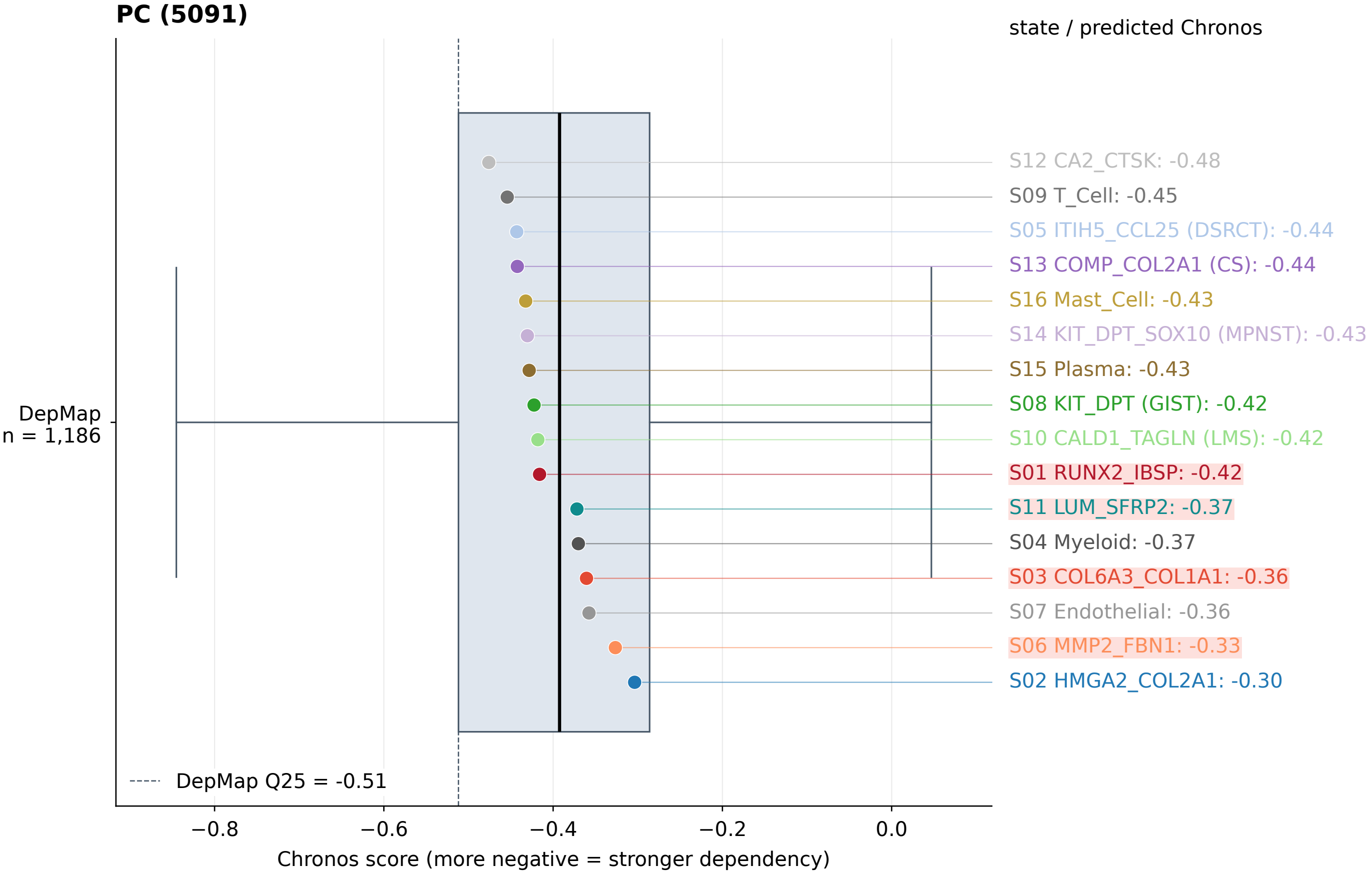

PC (5091)
state / predicted Chronos
S12 CA2_CTSK: -0.48
S09 T_Cell: -0.45
S05 ITIH5_CCL25 (DSRCT): -0.44
S13 COMP_COL2A1 (CS): -0.44
S16 Mast_Cell: -0.43
S14 KIT_DPT_SOX10 (MPNST): -0.43
S15 Plasma: -0.43
S08 KIT_DPT (GIST): -0.42
S10 CALD1_TAGLN (LMS): -0.42
S01 RUNX2_IBSP: -0.42
S11 LUM_SFRP2: -0.37
S04 Myeloid: -0.37
S03 COL6A3_COL1A1: -0.36
S07 Endothelial: -0.36
S06 MMP2_FBN1: -0.33
S02 HMGA2_COL2A1: -0.30
DepMap
n = 1,186
DepMap Q25 = -0.51
−0.8
−0.6
−0.4
−0.2
0.0
Chronos score (more negative = stronger dependency)

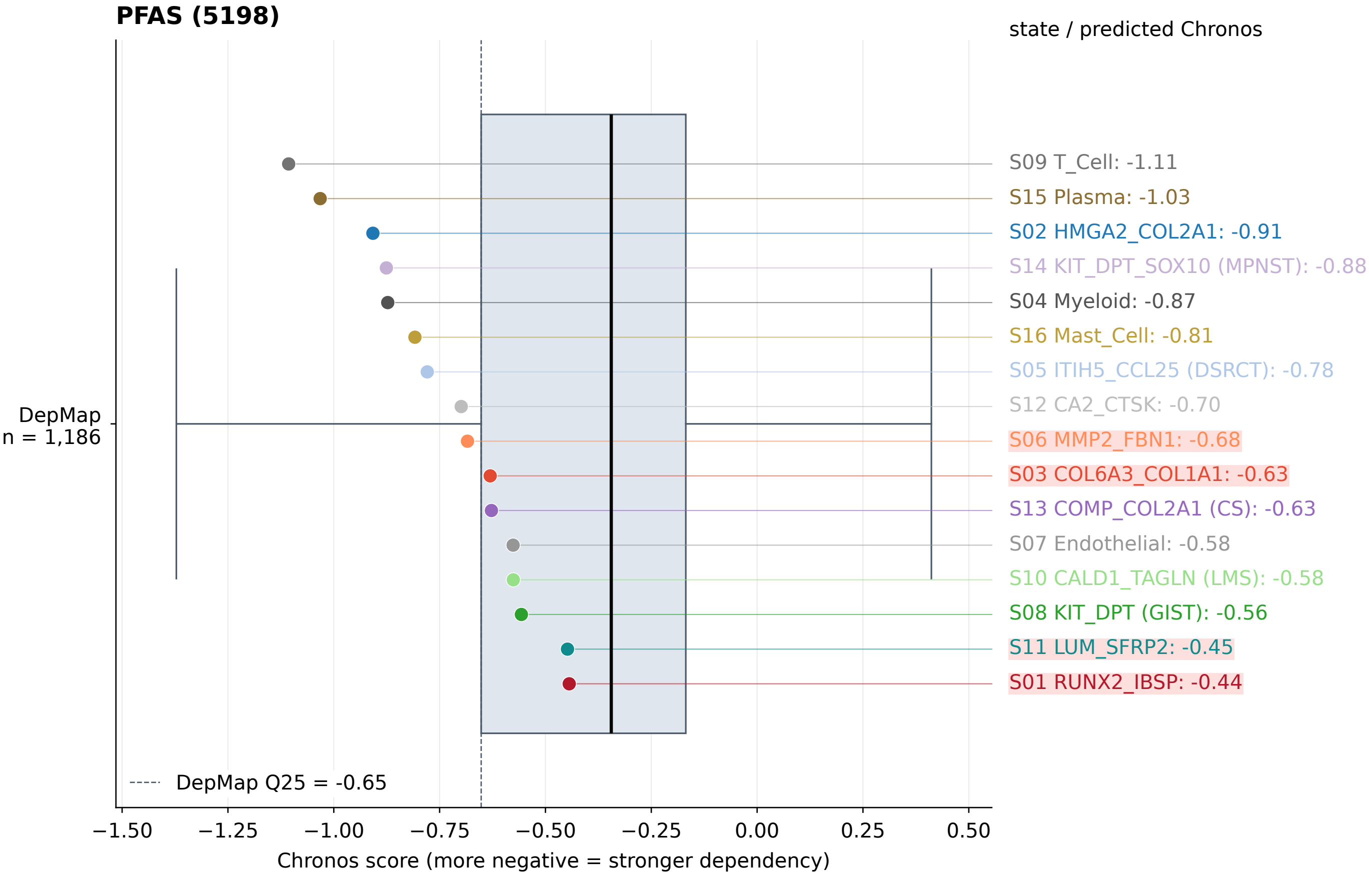

PFAS (5198)
state / predicted Chronos
S09 T_Cell: -1.11
S15 Plasma: -1.03
S02 HMGA2_COL2A1: -0.91
S14 KIT_DPT_SOX10 (MPNST): -0.88
S04 Myeloid: -0.87
S16 Mast_Cell: -0.81
S05 ITIH5_CCL25 (DSRCT): -0.78
S12 CA2_CTSK: -0.70
S06 MMP2_FBN1: -0.68
S03 COL6A3_COL1A1: -0.63
S13 COMP_COL2A1 (CS): -0.63
S07 Endothelial: -0.58
S10 CALD1_TAGLN (LMS): -0.58
S08 KIT_DPT (GIST): -0.56
S11 LUM_SFRP2: -0.45
S01 RUNX2_IBSP: -0.44
DepMap
n = 1,186
DepMap Q25 = -0.65
−1.50 −1.25 −1.00 −0.75 −0.50 −0.25 0.00 0.25 0.50
Chronos score (more negative = stronger dependency)

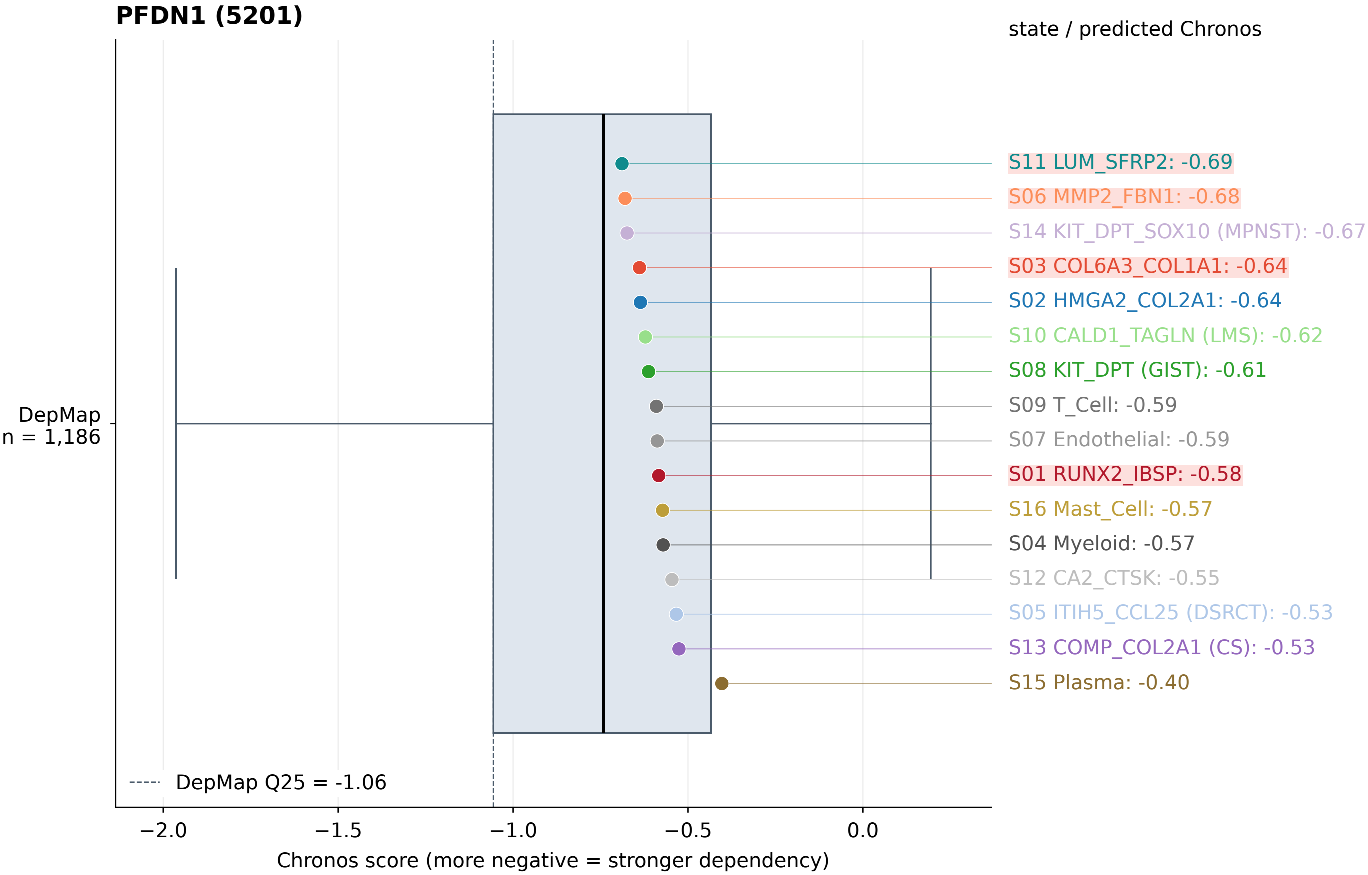

PFDN1 (5201)
state / predicted Chronos
S11 LUM_SFRP2: -0.69
S06 MMP2_FBN1: -0.68
S14 KIT_DPT_SOX10 (MPNST): -0.67
S03 COL6A3_COL1A1: -0.64
S02 HMGA2_COL2A1: -0.64
S10 CALD1_TAGLN (LMS): -0.62
S08 KIT_DPT (GIST): -0.61
S09 T_Cell: -0.59
S07 Endothelial: -0.59
S01 RUNX2_IBSP: -0.58
S16 Mast_Cell: -0.57
S04 Myeloid: -0.57
S12 CA2_CTSK: -0.55
S05 ITIH5_CCL25 (DSRCT): -0.53
S13 COMP_COL2A1 (CS): -0.53
S15 Plasma: -0.40
DepMap
n = 1,186
DepMap Q25 = -1.06
−2.0
−1.5
−1.0
−0.5
0.0
Chronos score (more negative = stronger dependency)

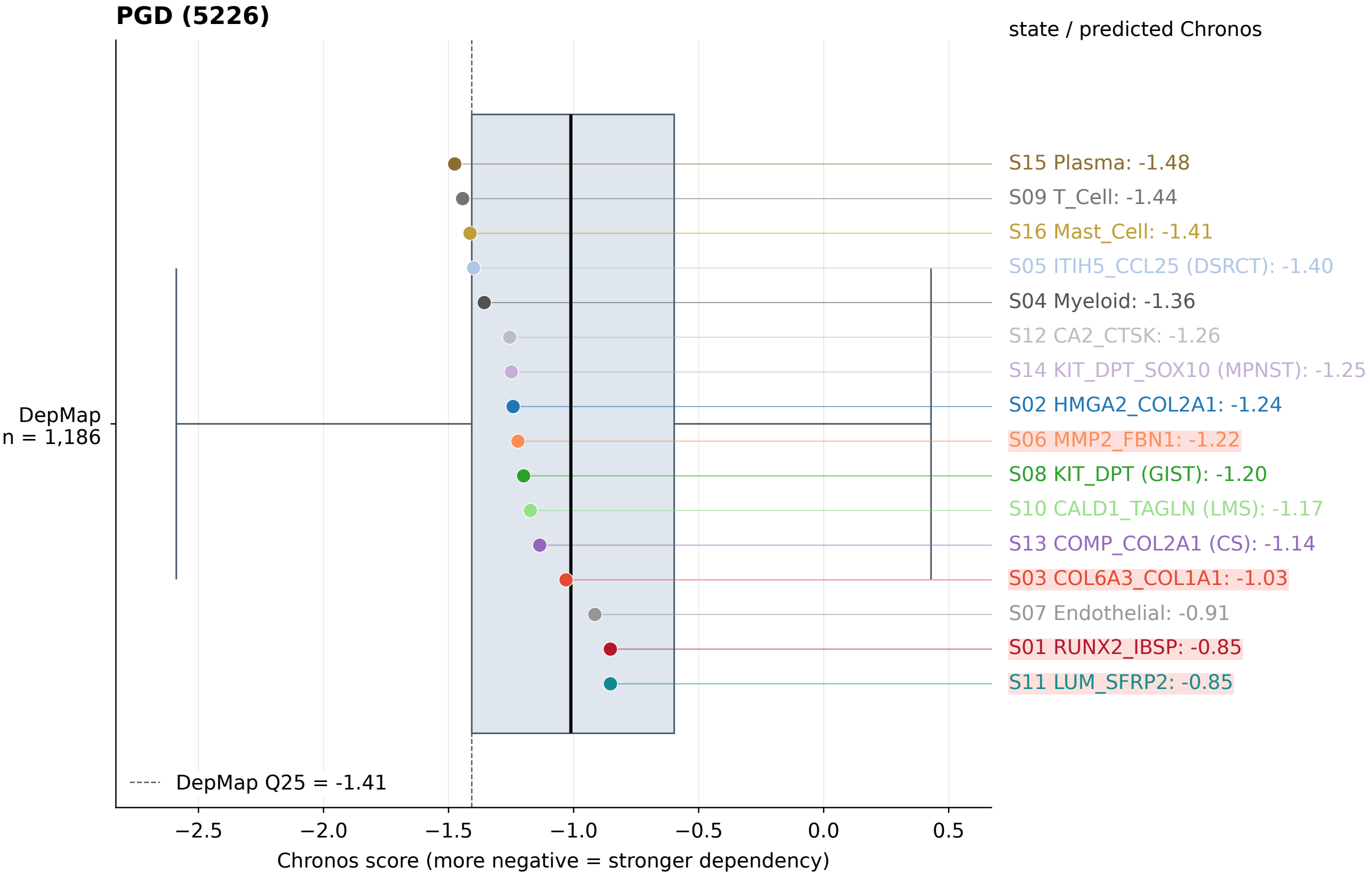

PGD (5226)
state / predicted Chronos
S15 Plasma: -1.48
S09 T_Cell: -1.44
S16 Mast_Cell: -1.41
S05 ITIH5_CCL25 (DSRCT): -1.40
S04 Myeloid: -1.36
S12 CA2_CTSK: -1.26
S14 KIT_DPT_SOX10 (MPNST): -1.25
S02 HMGA2_COL2A1: -1.24
S06 MMP2_FBN1: -1.22
S08 KIT_DPT (GIST): -1.20
S10 CALD1_TAGLN (LMS): -1.17
S13 COMP_COL2A1 (CS): -1.14
S03 COL6A3_COL1A1: -1.03
S07 Endothelial: -0.91
S01 RUNX2_IBSP: -0.85
S11 LUM_SFRP2: -0.85
DepMap
n = 1,186
DepMap Q25 = -1.41
−2.5 −2.0 −1.5 −1.0 −0.5 0.0 0.5
Chronos score (more negative = stronger dependency)

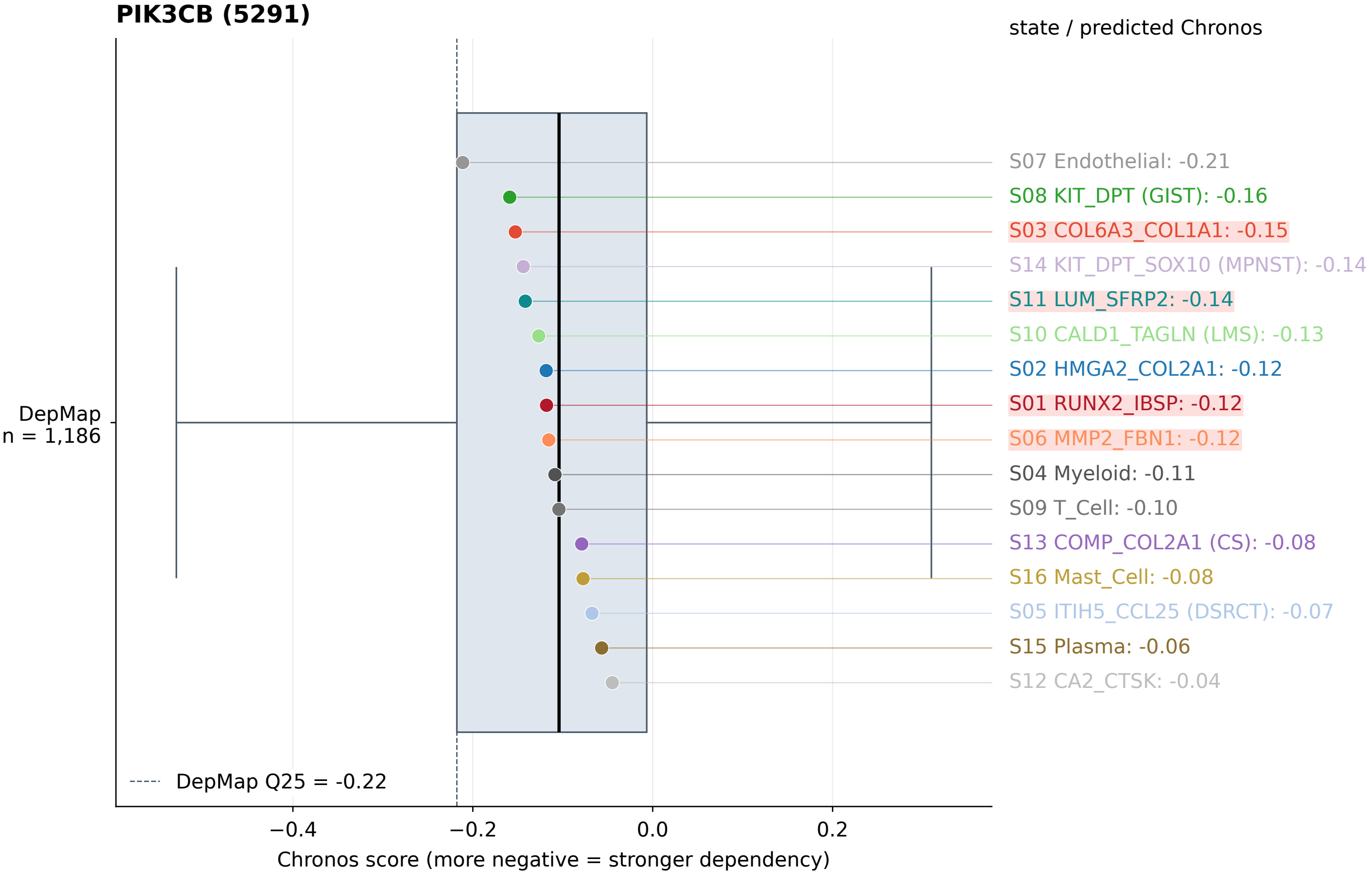

PIK3CB (5291)
state / predicted Chronos
S07 Endothelial: -0.21
S08 KIT_DPT (GIST): -0.16
S03 COL6A3_COL1A1: -0.15
S14 KIT_DPT_SOX10 (MPNST): -0.14
S11 LUM_SFRP2: -0.14
S10 CALD1_TAGLN (LMS): -0.13
S02 HMGA2_COL2A1: -0.12
S01 RUNX2_IBSP: -0.12
S06 MMP2_FBN1: -0.12
S04 Myeloid: -0.11
S09 T_Cell: -0.10
S13 COMP_COL2A1 (CS): -0.08
S16 Mast_Cell: -0.08
S05 ITIH5_CCL25 (DSRCT): -0.07
S15 Plasma: -0.06
S12 CA2_CTSK: -0.04
DepMap
n = 1,186
DepMap Q25 = -0.22
−0.4
−0.2
0.0
0.2
Chronos score (more negative = stronger dependency)

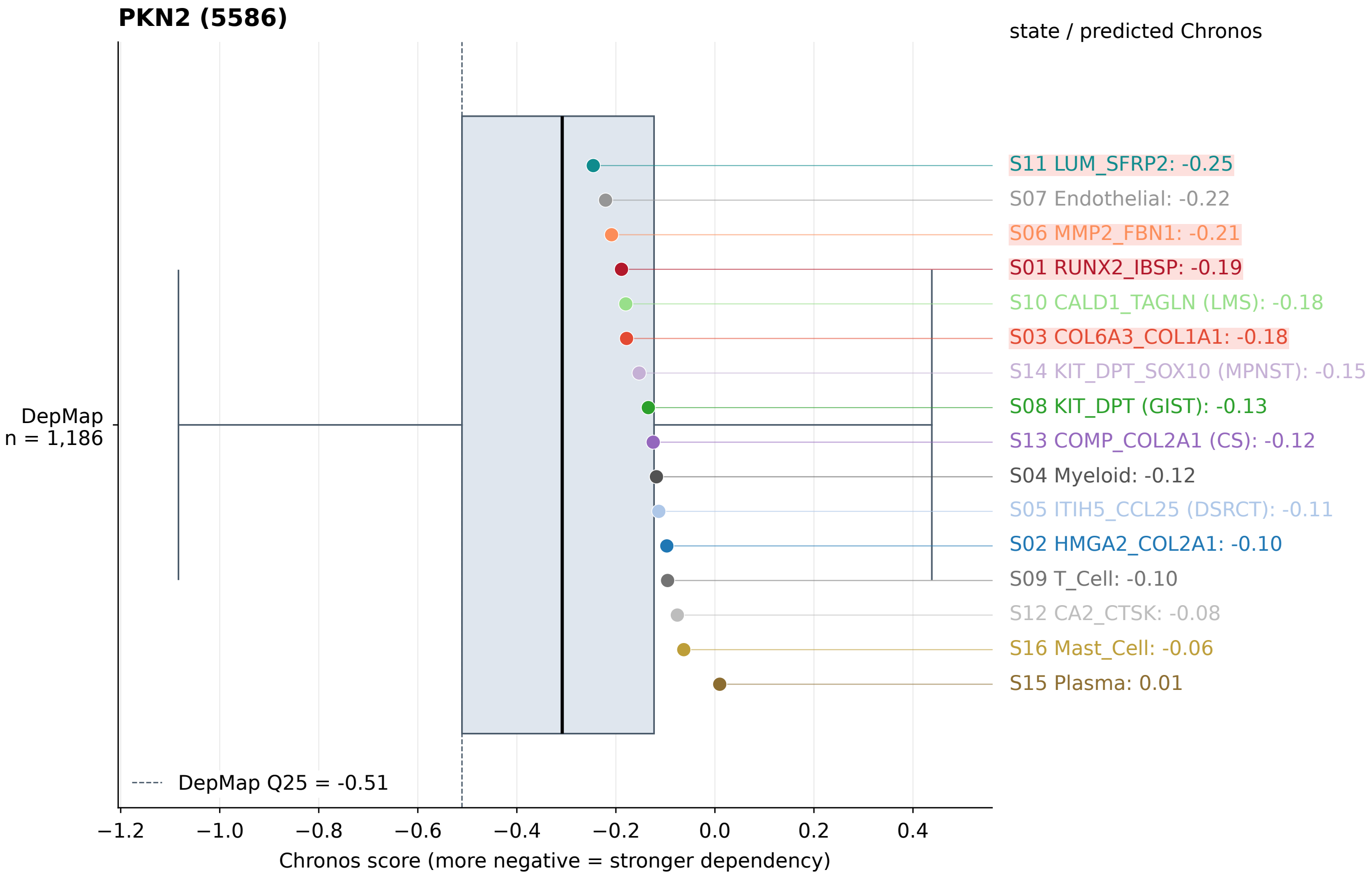

PKN2 (5586)
state / predicted Chronos
S11 LUM_SFRP2: -0.25
S07 Endothelial: -0.22
S06 MMP2_FBN1: -0.21
S01 RUNX2_IBSP: -0.19
S10 CALD1_TAGLN (LMS): -0.18
S03 COL6A3_COL1A1: -0.18
S14 KIT_DPT_SOX10 (MPNST): -0.15
S08 KIT_DPT (GIST): -0.13
S13 COMP_COL2A1 (CS): -0.12
S04 Myeloid: -0.12
S05 ITIH5_CCL25 (DSRCT): -0.11
S02 HMGA2_COL2A1: -0.10
S09 T_Cell: -0.10
S12 CA2_CTSK: -0.08
S16 Mast_Cell: -0.06
S15 Plasma: 0.01
DepMap
n = 1,186
DepMap Q25 = -0.51
−1.2 −1.0 −0.8 −0.6 −0.4 −0.2 0.0 0.2 0.4
Chronos score (more negative = stronger dependency)

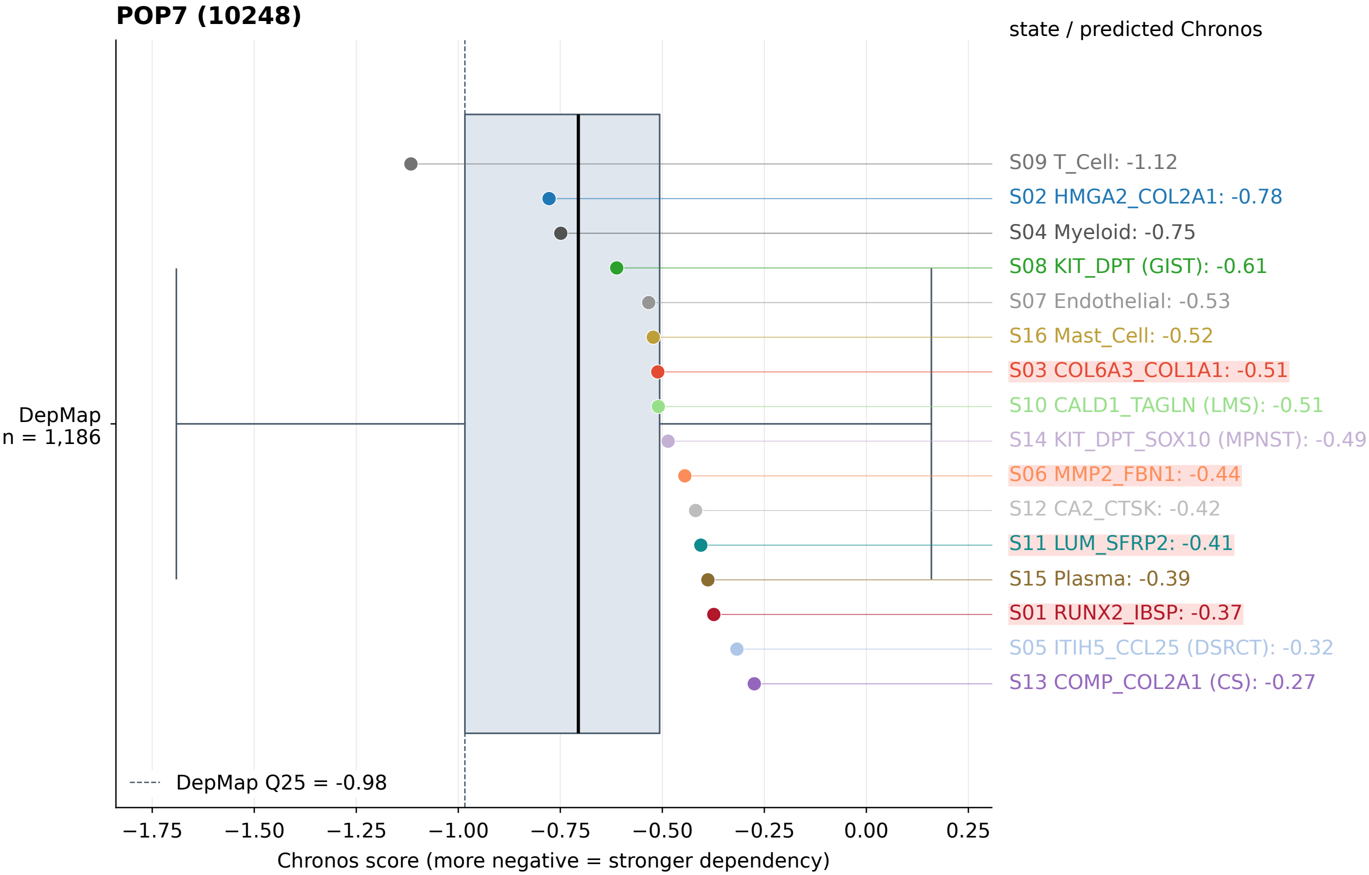

POP7 (10248)
state / predicted Chronos
S09 T_Cell: -1.12
S02 HMGA2_COL2A1: -0.78
S04 Myeloid: -0.75
S08 KIT_DPT (GIST): -0.61
S07 Endothelial: -0.53
S16 Mast_Cell: -0.52
S03 COL6A3_COL1A1: -0.51
S10 CALD1_TAGLN (LMS): -0.51
S14 KIT_DPT_SOX10 (MPNST): -0.49
S06 MMP2_FBN1: -0.44
S12 CA2_CTSK: -0.42
S11 LUM_SFRP2: -0.41
S15 Plasma: -0.39
S01 RUNX2_IBSP: -0.37
S05 ITIH5_CCL25 (DSRCT): -0.32
S13 COMP_COL2A1 (CS): -0.27
DepMap
n = 1,186
DepMap Q25 = -0.98
−1.75 −1.50 −1.25 −1.00 −0.75 −0.50 −0.25 0.00 0.25
Chronos score (more negative = stronger dependency)

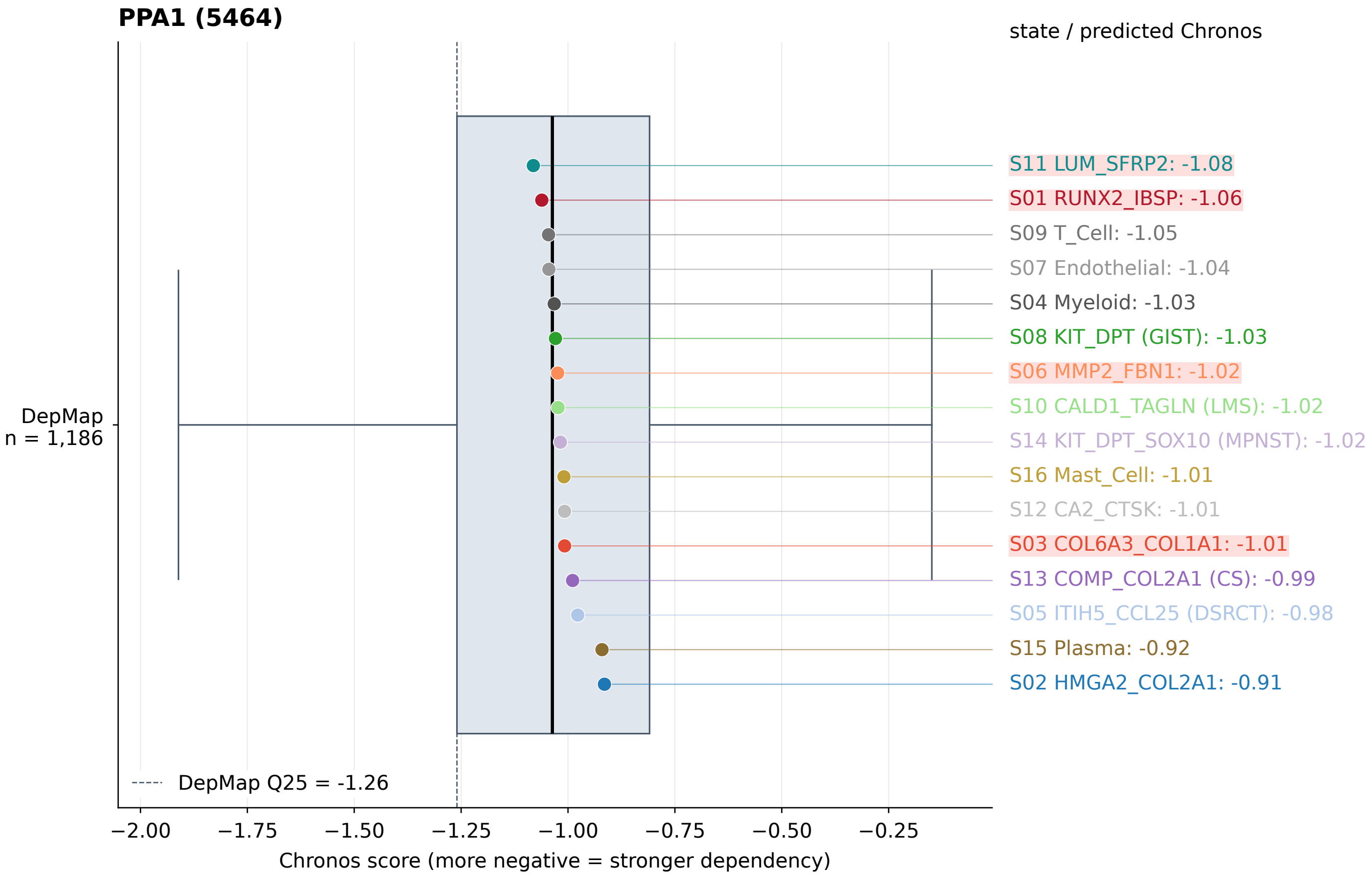

PPA1 (5464)
state / predicted Chronos
S11 LUM_SFRP2: -1.08
S01 RUNX2_IBSP: -1.06
S09 T_Cell: -1.05
S07 Endothelial: -1.04
S04 Myeloid: -1.03
S08 KIT_DPT (GIST): -1.03
S06 MMP2_FBN1: -1.02
S10 CALD1_TAGLN (LMS): -1.02
S14 KIT_DPT_SOX10 (MPNST): -1.02
S16 Mast_Cell: -1.01
S12 CA2_CTSK: -1.01
S03 COL6A3_COL1A1: -1.01
S13 COMP_COL2A1 (CS): -0.99
S05 ITIH5_CCL25 (DSRCT): -0.98
S15 Plasma: -0.92
S02 HMGA2_COL2A1: -0.91
DepMap
n = 1,186
DepMap Q25 = -1.26
−2.00
−1.75
−1.50
−1.25
−1.00
−0.75
−0.50
−0.25
Chronos score (more negative = stronger dependency)

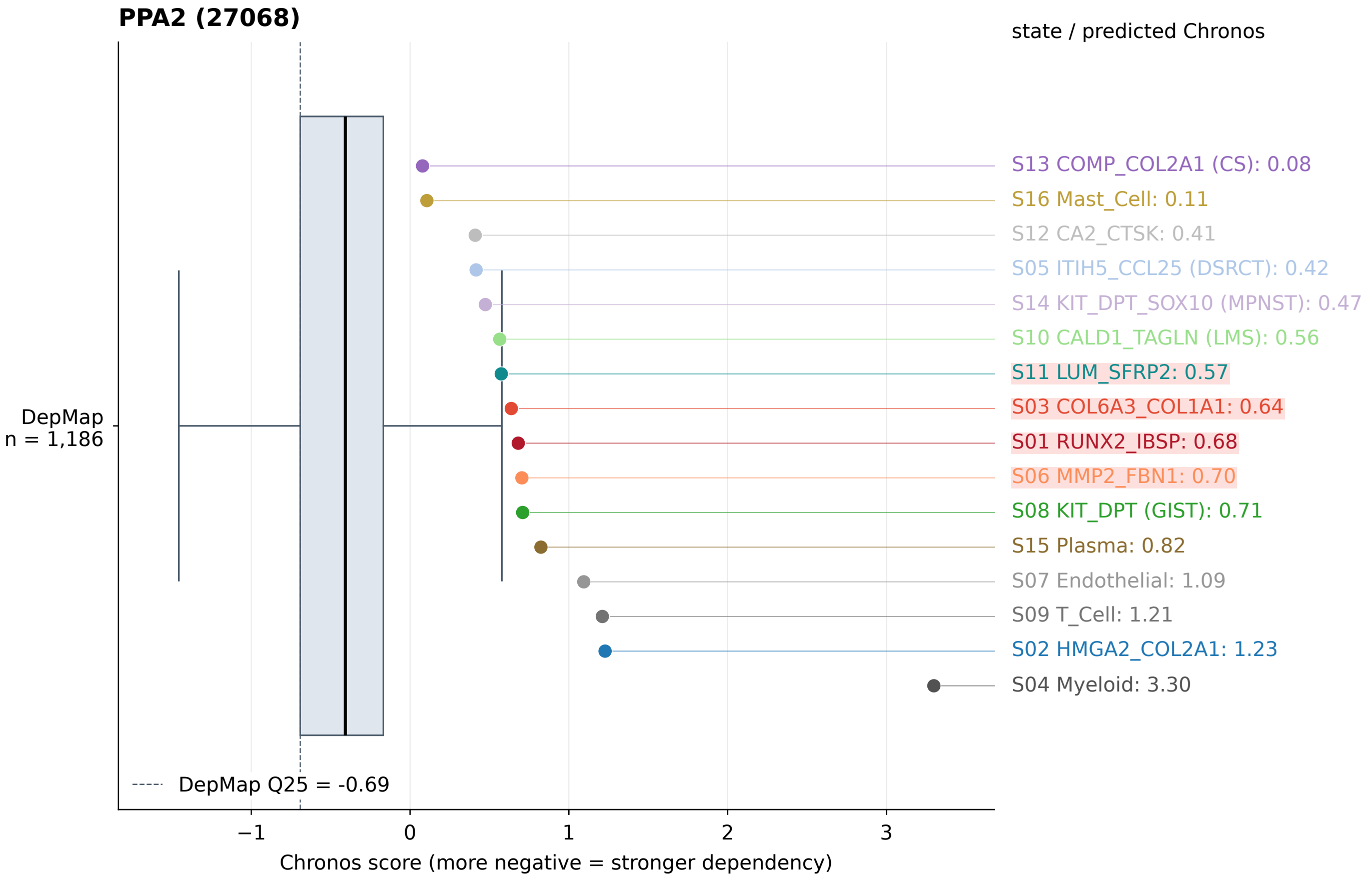

PPA2 (27068)
state / predicted Chronos
S13 COMP_COL2A1 (CS): 0.08
S16 Mast_Cell: 0.11
S12 CA2_CTSK: 0.41
S05 ITIH5_CCL25 (DSRCT): 0.42
S14 KIT_DPT_SOX10 (MPNST): 0.47
S10 CALD1_TAGLN (LMS): 0.56
S11 LUM_SFRP2: 0.57
S03 COL6A3_COL1A1: 0.64
S01 RUNX2_IBSP: 0.68
S06 MMP2_FBN1: 0.70
S08 KIT_DPT (GIST): 0.71
S15 Plasma: 0.82
S07 Endothelial: 1.09
S09 T_Cell: 1.21
S02 HMGA2_COL2A1: 1.23
S04 Myeloid: 3.30
DepMap
n = 1,186
DepMap Q25 = -0.69
−1
0
1
2
3
Chronos score (more negative = stronger dependency)

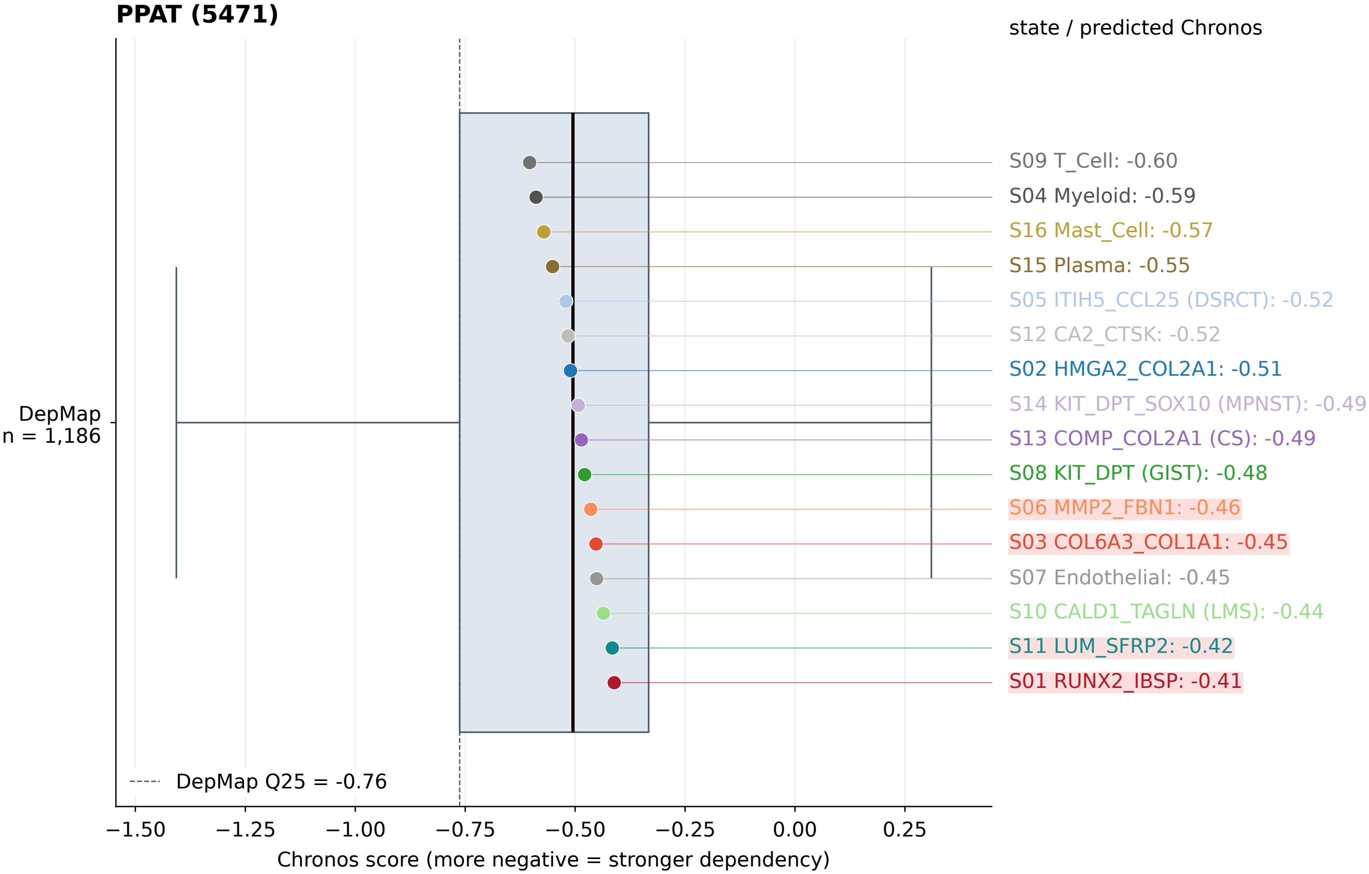


PPAT (5471)
state / predicted Chronos
S09 T_Cell: -0.60
S04 Myeloid: -0.59
S16 Mast_Cell: -0.57
S15 Plasma: -0.55
S05 ITIH5_CCL25 (DSRCT): -0.52
S12 CA2_CTSK: -0.52
S02 HMGA2_COL2A1: -0.51
S14 KIT_DPT_SOX10 (MPNST): -0.49
S13 COMP_COL2A1 (CS): -0.49
S08 KIT_DPT (GIST): -0.48
S06 MMP2_FBN1: -0.46
S03 COL6A3_COL1A1: -0.45
S07 Endothelial: -0.45
S10 CALD1_TAGLN (LMS): -0.44
S11 LUM_SFRP2: -0.42
S01 RUNX2_IBSP: -0.41
DepMap
n = 1,186
DepMap Q25 = -0.76
−1.50 −1.25 −1.00 −0.75 −0.50 −0.25 0.00 0.25
Chronos score (more negative = stronger dependency)

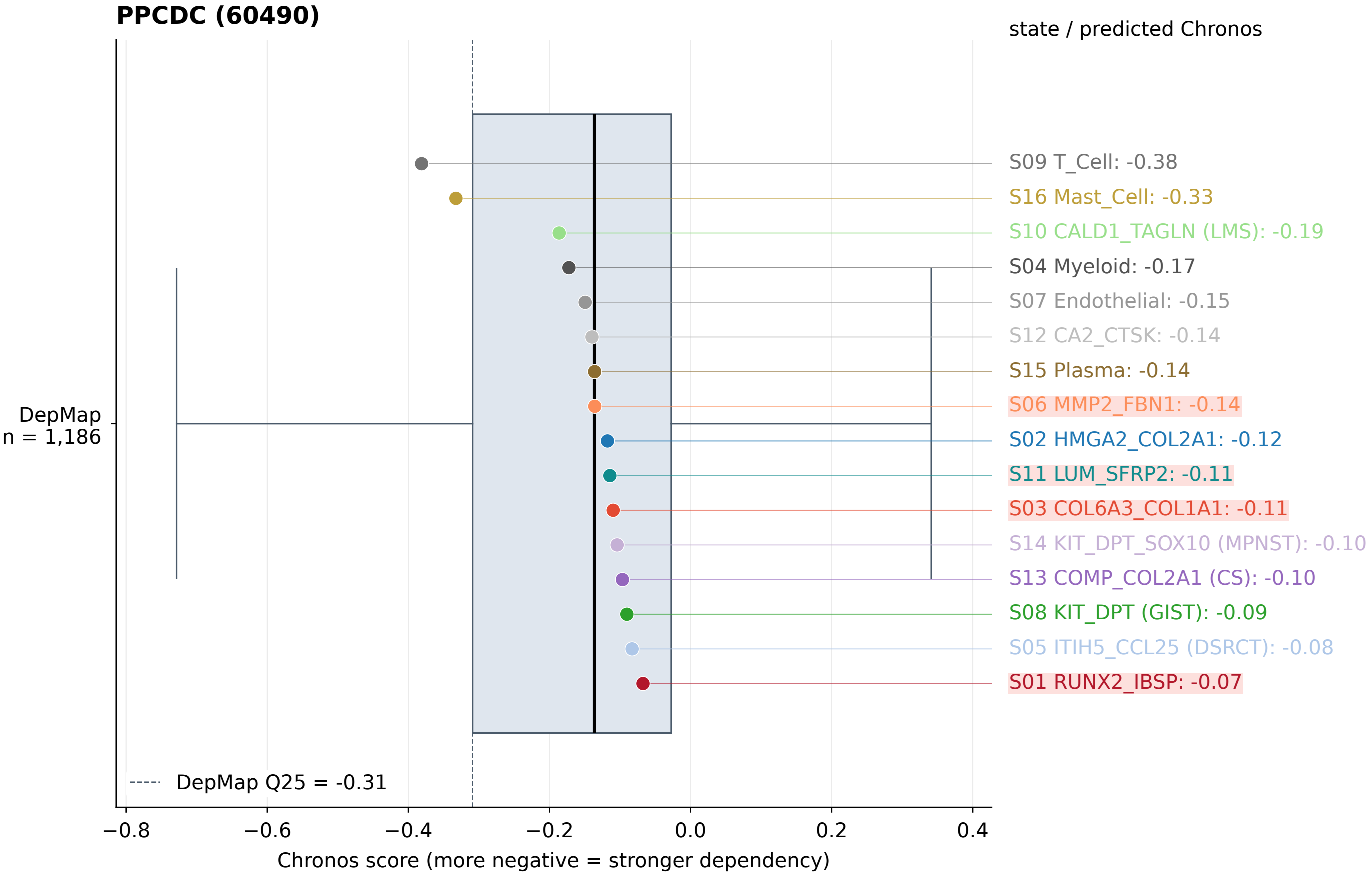

PPCDC (60490)
state / predicted Chronos
S09 T_Cell: -0.38
S16 Mast_Cell: -0.33
S10 CALD1_TAGLN (LMS): -0.19
S04 Myeloid: -0.17
S07 Endothelial: -0.15
S12 CA2_CTSK: -0.14
S15 Plasma: -0.14
S06 MMP2_FBN1: -0.14
S02 HMGA2_COL2A1: -0.12
S11 LUM_SFRP2: -0.11
S03 COL6A3_COL1A1: -0.11
S14 KIT_DPT_SOX10 (MPNST): -0.10
S13 COMP_COL2A1 (CS): -0.10
S08 KIT_DPT (GIST): -0.09
S05 ITIH5_CCL25 (DSRCT): -0.08
S01 RUNX2_IBSP: -0.07
DepMap
n = 1,186
DepMap Q25 = -0.31
−0.8
−0.6
−0.4
−0.2
0.0
0.2
0.4
Chronos score (more negative = stronger dependency)

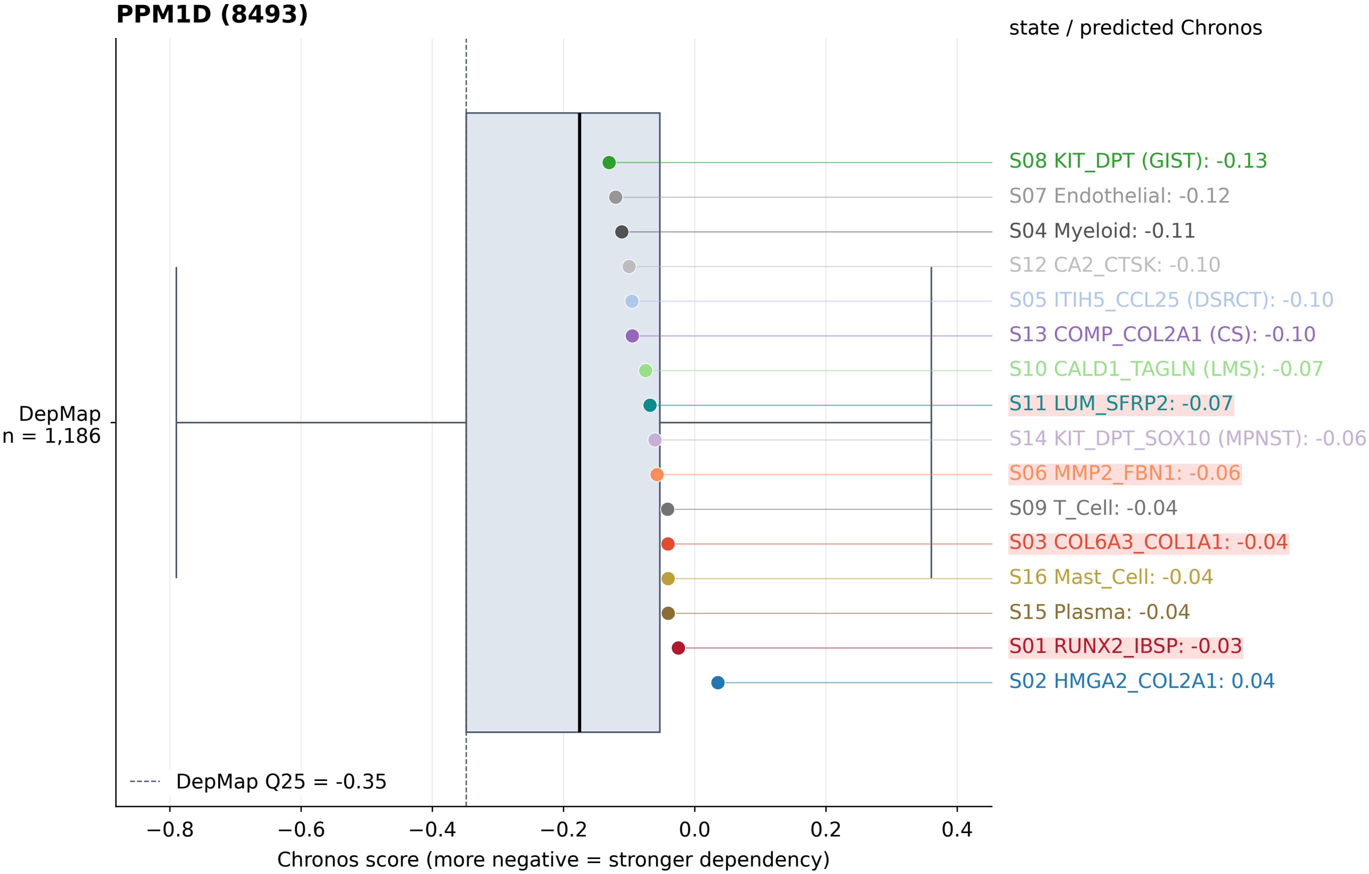

PPM1D (8493)
state / predicted Chronos
S08 KIT_DPT (GIST): -0.13
S07 Endothelial: -0.12
S04 Myeloid: -0.11
S12 CA2_CTSK: -0.10
S05 ITIH5_CCL25 (DSRCT): -0.10
S13 COMP_COL2A1 (CS): -0.10
S10 CALD1_TAGLN (LMS): -0.07
S11 LUM_SFRP2: -0.07
S14 KIT_DPT_SOX10 (MPNST): -0.06
S06 MMP2_FBN1: -0.06
S09 T_Cell: -0.04
S03 COL6A3_COL1A1: -0.04
S16 Mast_Cell: -0.04
S15 Plasma: -0.04
S01 RUNX2_IBSP: -0.03
S02 HMGA2_COL2A1: 0.04
DepMap
n = 1,186
DepMap Q25 = -0.35
−0.8 −0.6 −0.4 −0.2 0.0 0.2 0.4
Chronos score (more negative = stronger dependency)

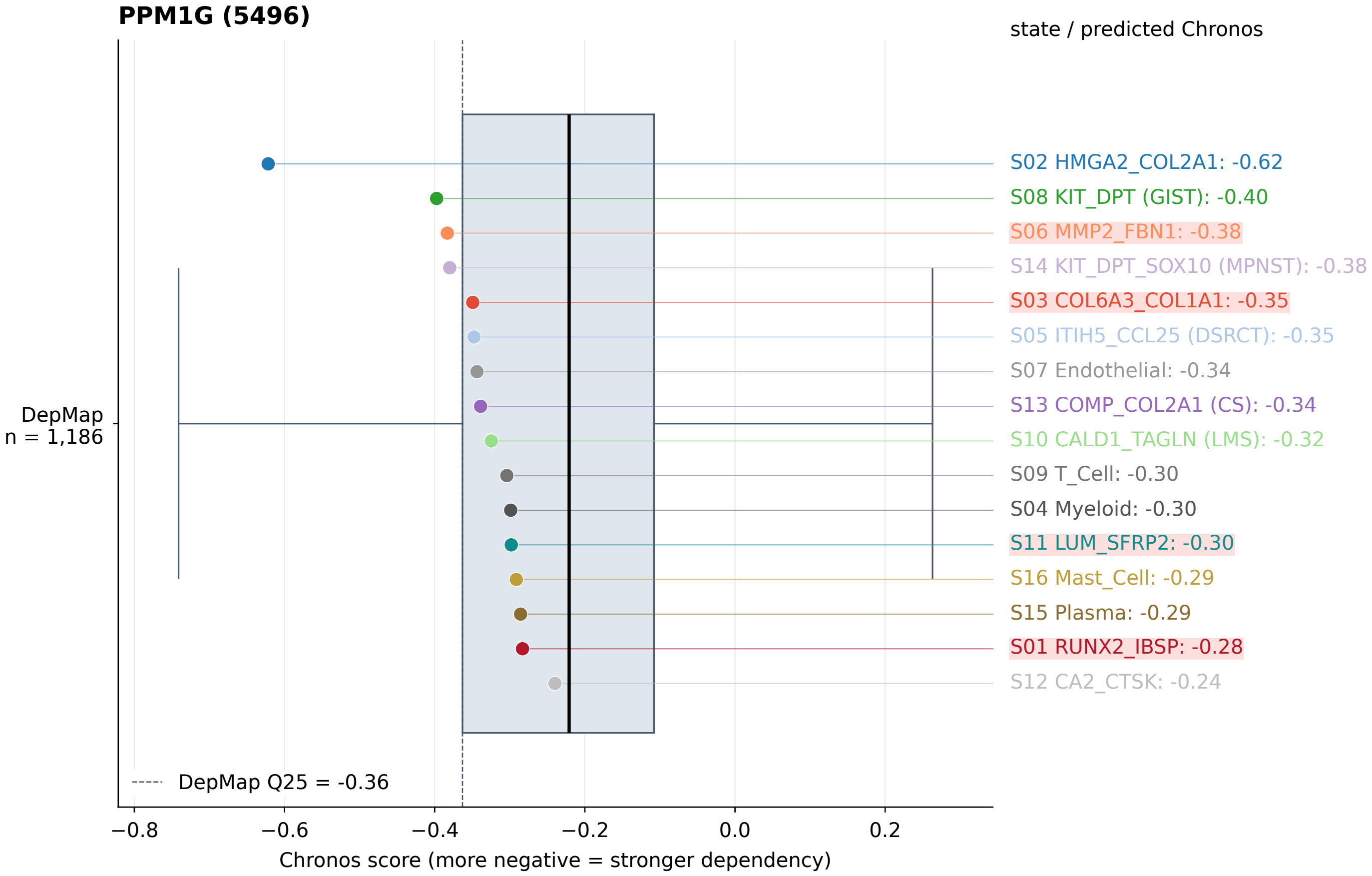

PPM1G (5496)
state / predicted Chronos
S02 HMGA2_COL2A1: -0.62
S08 KIT_DPT (GIST): -0.40
S06 MMP2_FBN1: -0.38
S14 KIT_DPT_SOX10 (MPNST): -0.38
S03 COL6A3_COL1A1: -0.35
S05 ITIH5_CCL25 (DSRCT): -0.35
S07 Endothelial: -0.34
S13 COMP_COL2A1 (CS): -0.34
S10 CALD1_TAGLN (LMS): -0.32
S09 T_Cell: -0.30
S04 Myeloid: -0.30
S11 LUM_SFRP2: -0.30
S16 Mast_Cell: -0.29
S15 Plasma: -0.29
S01 RUNX2_IBSP: -0.28
S12 CA2_CTSK: -0.24
DepMap
n = 1,186
DepMap Q25 = -0.36
−0.8
−0.6
−0.4
−0.2
0.0
0.2
Chronos score (more negative = stronger dependency)

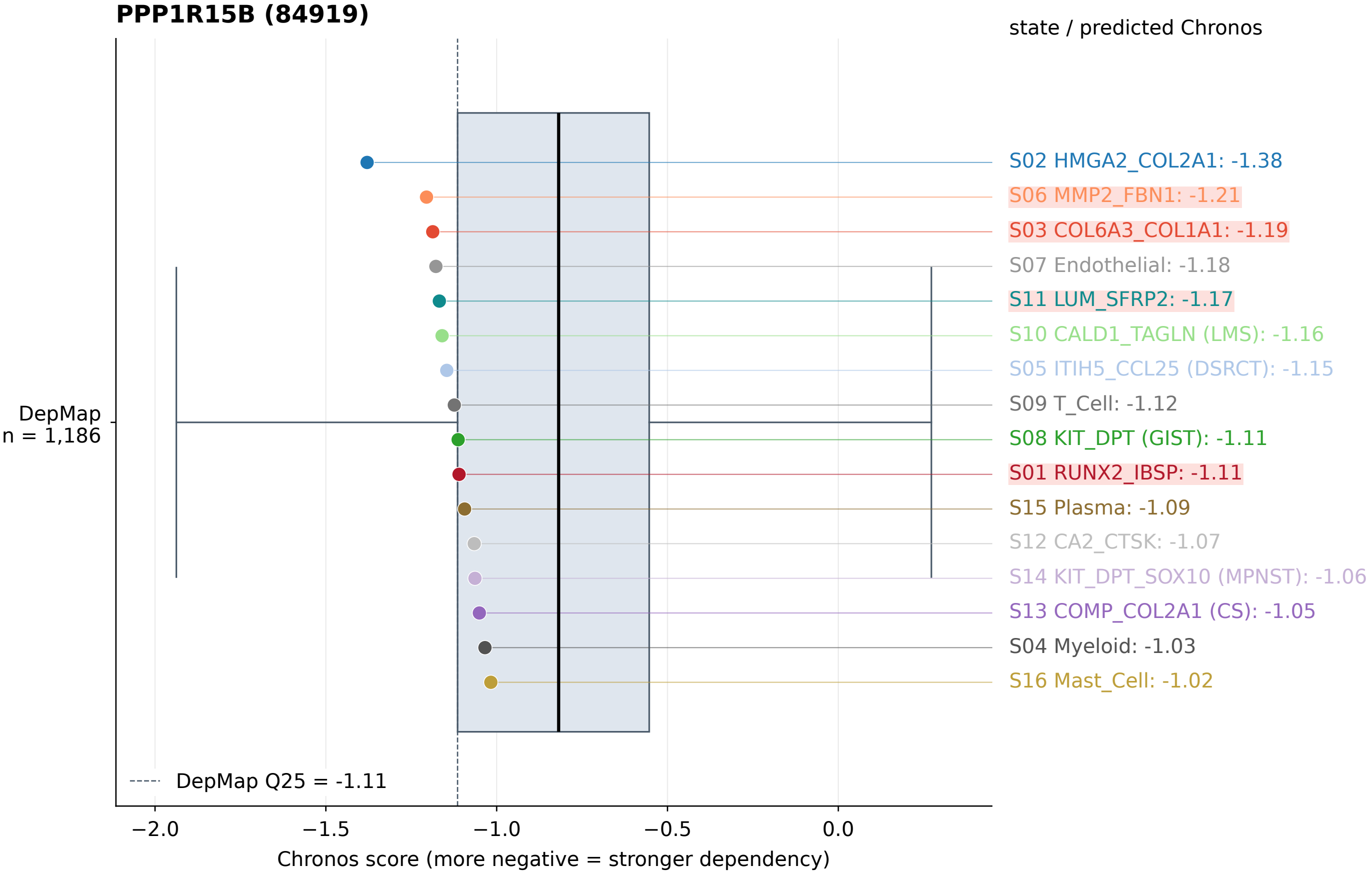

PPP1R15B (84919)
state / predicted Chronos
S02 HMGA2_COL2A1: -1.38
S06 MMP2_FBN1: -1.21
S03 COL6A3_COL1A1: -1.19
S07 Endothelial: -1.18
S11 LUM_SFRP2: -1.17
S10 CALD1_TAGLN (LMS): -1.16
S05 ITIH5_CCL25 (DSRCT): -1.15
S09 T_Cell: -1.12
S08 KIT_DPT (GIST): -1.11
S01 RUNX2_IBSP: -1.11
S15 Plasma: -1.09
S12 CA2_CTSK: -1.07
S14 KIT_DPT_SOX10 (MPNST): -1.06
S13 COMP_COL2A1 (CS): -1.05
S04 Myeloid: -1.03
S16 Mast_Cell: -1.02
DepMap
n = 1,186
DepMap Q25 = -1.11
−2.0
−1.5
−1.0
−0.5
0.0
Chronos score (more negative = stronger dependency)

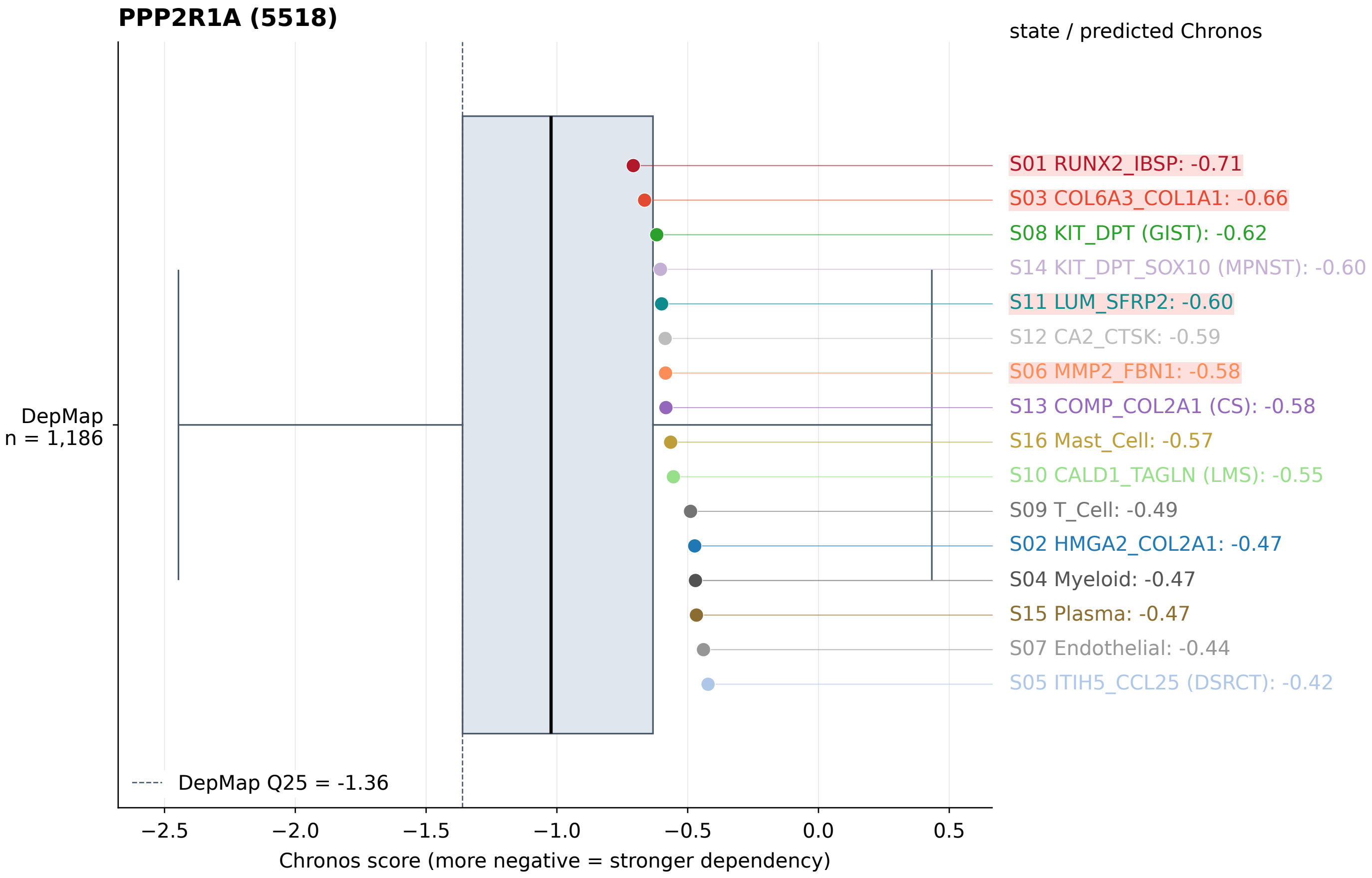

PPP2R1A (5518)
state / predicted Chronos
S01 RUNX2_IBSP: -0.71
S03 COL6A3_COL1A1: -0.66
S08 KIT_DPT (GIST): -0.62
S14 KIT_DPT_SOX10 (MPNST): -0.60
S11 LUM_SFRP2: -0.60
S12 CA2_CTSK: -0.59
S06 MMP2_FBN1: -0.58
S13 COMP_COL2A1 (CS): -0.58
S16 Mast_Cell: -0.57
S10 CALD1_TAGLN (LMS): -0.55
S09 T_Cell: -0.49
S02 HMGA2_COL2A1: -0.47
S04 Myeloid: -0.47
S15 Plasma: -0.47
S07 Endothelial: -0.44
S05 ITIH5_CCL25 (DSRCT): -0.42
DepMap
n = 1,186
DepMap Q25 = -1.36
−2.5
−2.0
−1.5
−1.0
−0.5
0.0
0.5
Chronos score (more negative = stronger dependency)

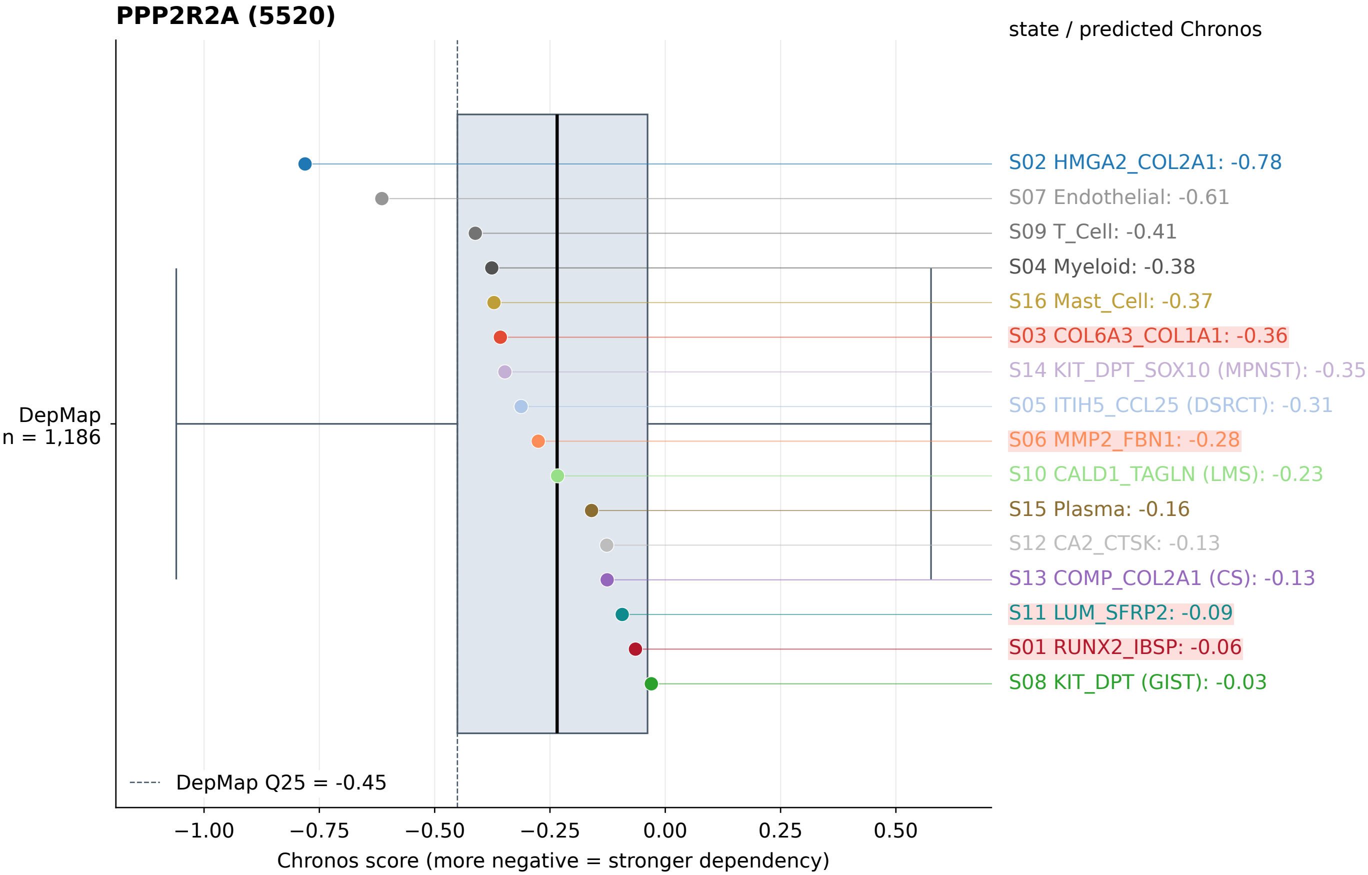

PPP2R2A (5520)
state / predicted Chronos
S02 HMGA2_COL2A1: -0.78
S07 Endothelial: -0.61
S09 T_Cell: -0.41
S04 Myeloid: -0.38
S16 Mast_Cell: -0.37
S03 COL6A3_COL1A1: -0.36
S14 KIT_DPT_SOX10 (MPNST): -0.35
S05 ITIH5_CCL25 (DSRCT): -0.31
S06 MMP2_FBN1: -0.28
S10 CALD1_TAGLN (LMS): -0.23
S15 Plasma: -0.16
S12 CA2_CTSK: -0.13
S13 COMP_COL2A1 (CS): -0.13
S11 LUM_SFRP2: -0.09
S01 RUNX2_IBSP: -0.06
S08 KIT_DPT (GIST): -0.03
DepMap
n = 1,186
DepMap Q25 = -0.45
−1.00 −0.75 −0.50 −0.25 0.00 0.25 0.50
Chronos score (more negative = stronger dependency)

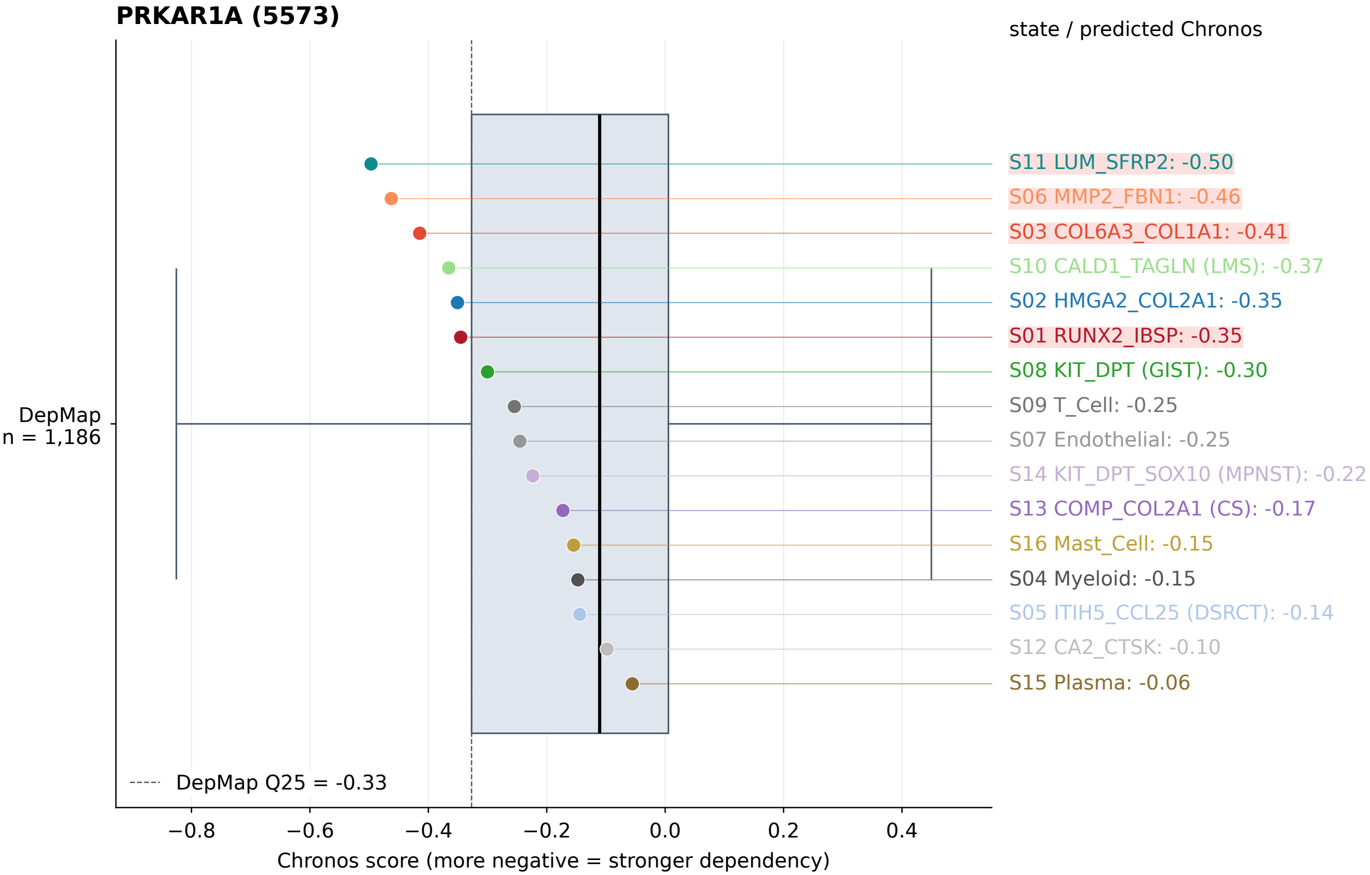

PRKAR1A (5573)
state / predicted Chronos
S11 LUM_SFRP2: -0.50
S06 MMP2_FBN1: -0.46
S03 COL6A3_COL1A1: -0.41
S10 CALD1_TAGLN (LMS): -0.37
S02 HMGA2_COL2A1: -0.35
S01 RUNX2_IBSP: -0.35
S08 KIT_DPT (GIST): -0.30
S09 T_Cell: -0.25
S07 Endothelial: -0.25
S14 KIT_DPT_SOX10 (MPNST): -0.22
S13 COMP_COL2A1 (CS): -0.17
S16 Mast_Cell: -0.15
S04 Myeloid: -0.15
S05 ITIH5_CCL25 (DSRCT): -0.14
S12 CA2_CTSK: -0.10
S15 Plasma: -0.06
DepMap
n = 1,186
DepMap Q25 = -0.33
−0.8
−0.6
−0.4
−0.2
0.0
0.2
0.4
Chronos score (more negative = stronger dependency)

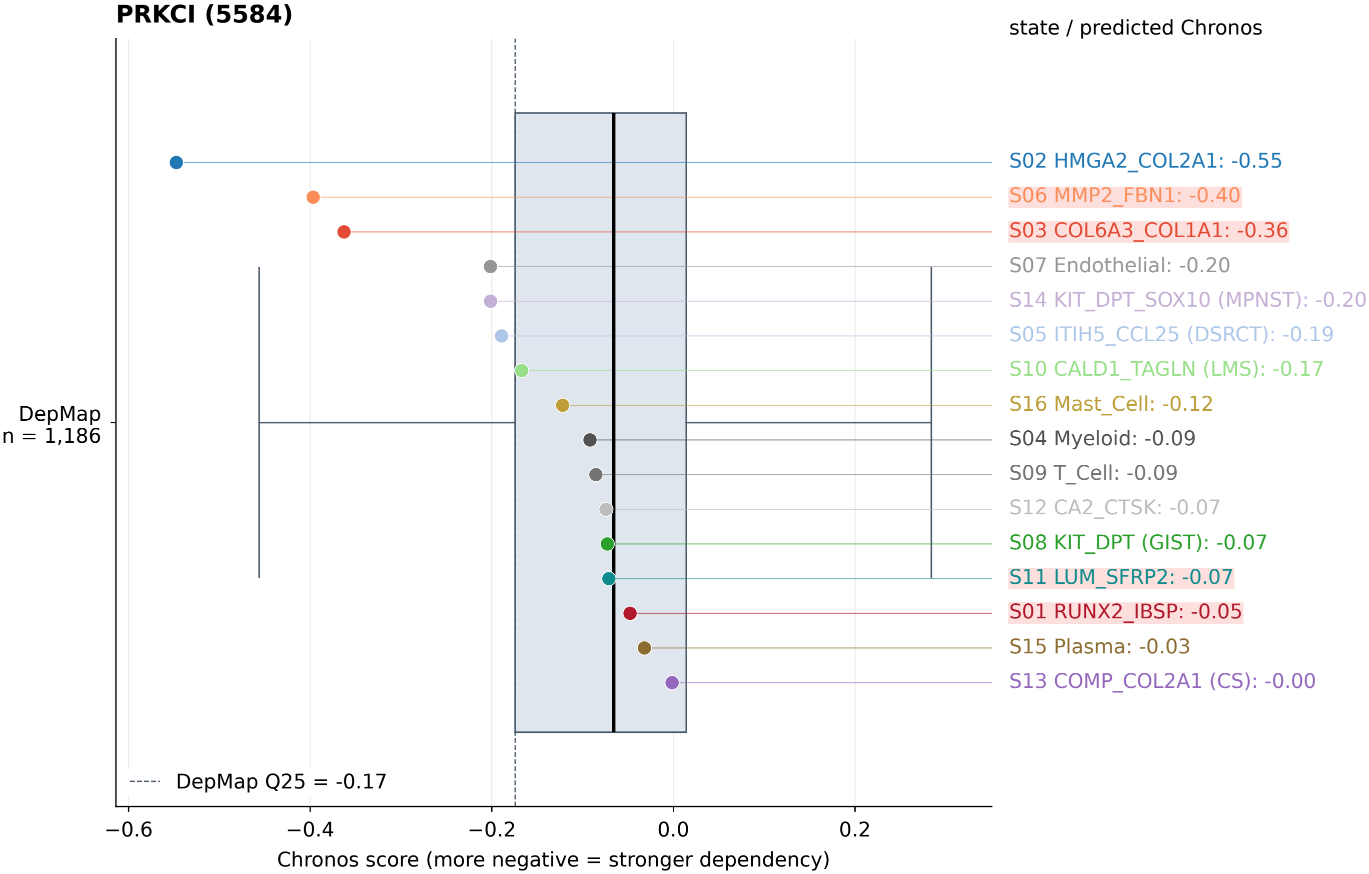

PRKCI (5584)
state / predicted Chronos
S02 HMGA2_COL2A1: -0.55
S06 MMP2_FBN1: -0.40
S03 COL6A3_COL1A1: -0.36
S07 Endothelial: -0.20
S14 KIT_DPT_SOX10 (MPNST): -0.20
S05 ITIH5_CCL25 (DSRCT): -0.19
S10 CALD1_TAGLN (LMS): -0.17
S16 Mast_Cell: -0.12
S04 Myeloid: -0.09
S09 T_Cell: -0.09
S12 CA2_CTSK: -0.07
S08 KIT_DPT (GIST): -0.07
S11 LUM_SFRP2: -0.07
S01 RUNX2_IBSP: -0.05
S15 Plasma: -0.03
S13 COMP_COL2A1 (CS): -0.00
DepMap
n = 1,186
DepMap Q25 = -0.17
−0.6
−0.4
−0.2
0.0
0.2
Chronos score (more negative = stronger dependency)

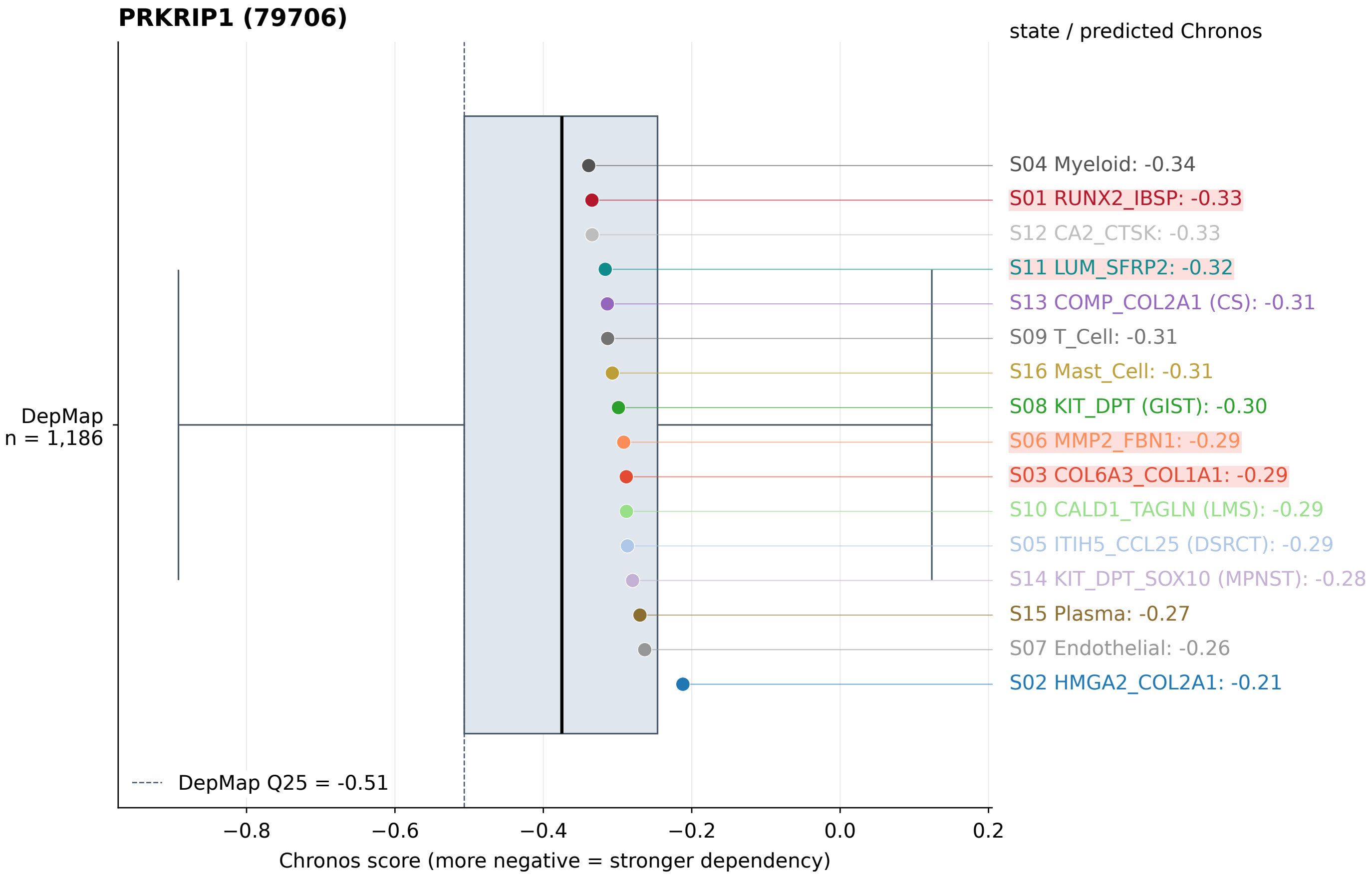

PRKRIP1 (79706)
state / predicted Chronos
S04 Myeloid: -0.34
S01 RUNX2_IBSP: -0.33
S12 CA2_CTSK: -0.33
S11 LUM_SFRP2: -0.32
S13 COMP_COL2A1 (CS): -0.31
S09 T_Cell: -0.31
S16 Mast_Cell: -0.31
S08 KIT_DPT (GIST): -0.30
S06 MMP2_FBN1: -0.29
S03 COL6A3_COL1A1: -0.29
S10 CALD1_TAGLN (LMS): -0.29
S05 ITIH5_CCL25 (DSRCT): -0.29
S14 KIT_DPT_SOX10 (MPNST): -0.28
S15 Plasma: -0.27
S07 Endothelial: -0.26
S02 HMGA2_COL2A1: -0.21
DepMap
n = 1,186
DepMap Q25 = -0.51
−0.8 −0.6 −0.4 −0.2 0.0 0.2
Chronos score (more negative = stronger dependency)

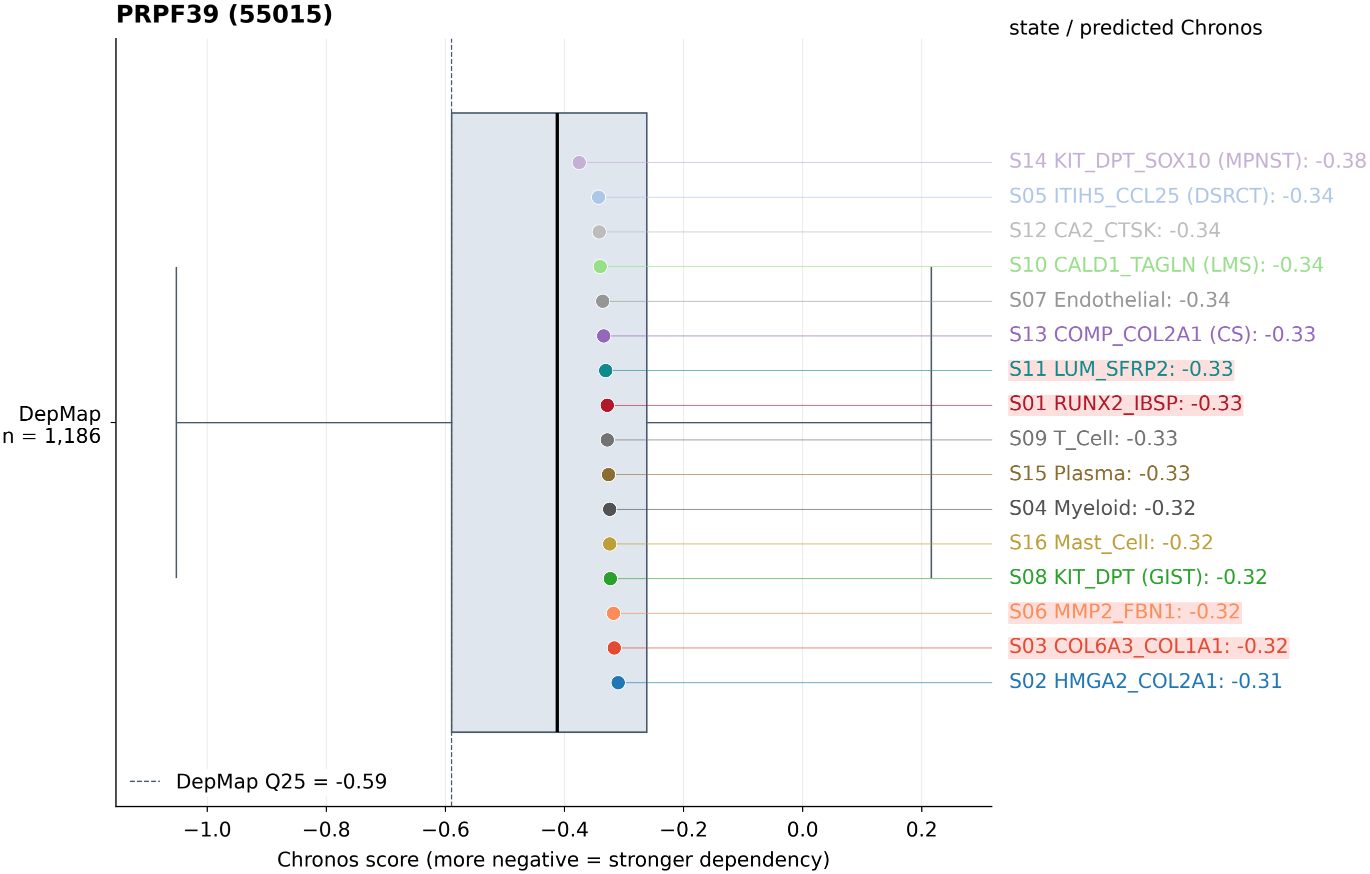

PRPF39 (55015)
state / predicted Chronos
S14 KIT_DPT_SOX10 (MPNST): -0.38
S05 ITIH5_CCL25 (DSRCT): -0.34
S12 CA2_CTSK: -0.34
S10 CALD1_TAGLN (LMS): -0.34
S07 Endothelial: -0.34
S13 COMP_COL2A1 (CS): -0.33
S11 LUM_SFRP2: -0.33
S01 RUNX2_IBSP: -0.33
S09 T_Cell: -0.33
S15 Plasma: -0.33
S04 Myeloid: -0.32
S16 Mast_Cell: -0.32
S08 KIT_DPT (GIST): -0.32
S06 MMP2_FBN1: -0.32
S03 COL6A3_COL1A1: -0.32
S02 HMGA2_COL2A1: -0.31
DepMap
n = 1,186
DepMap Q25 = -0.59
−1.0 −0.8 −0.6 −0.4 −0.2 0.0 0.2
Chronos score (more negative = stronger dependency)

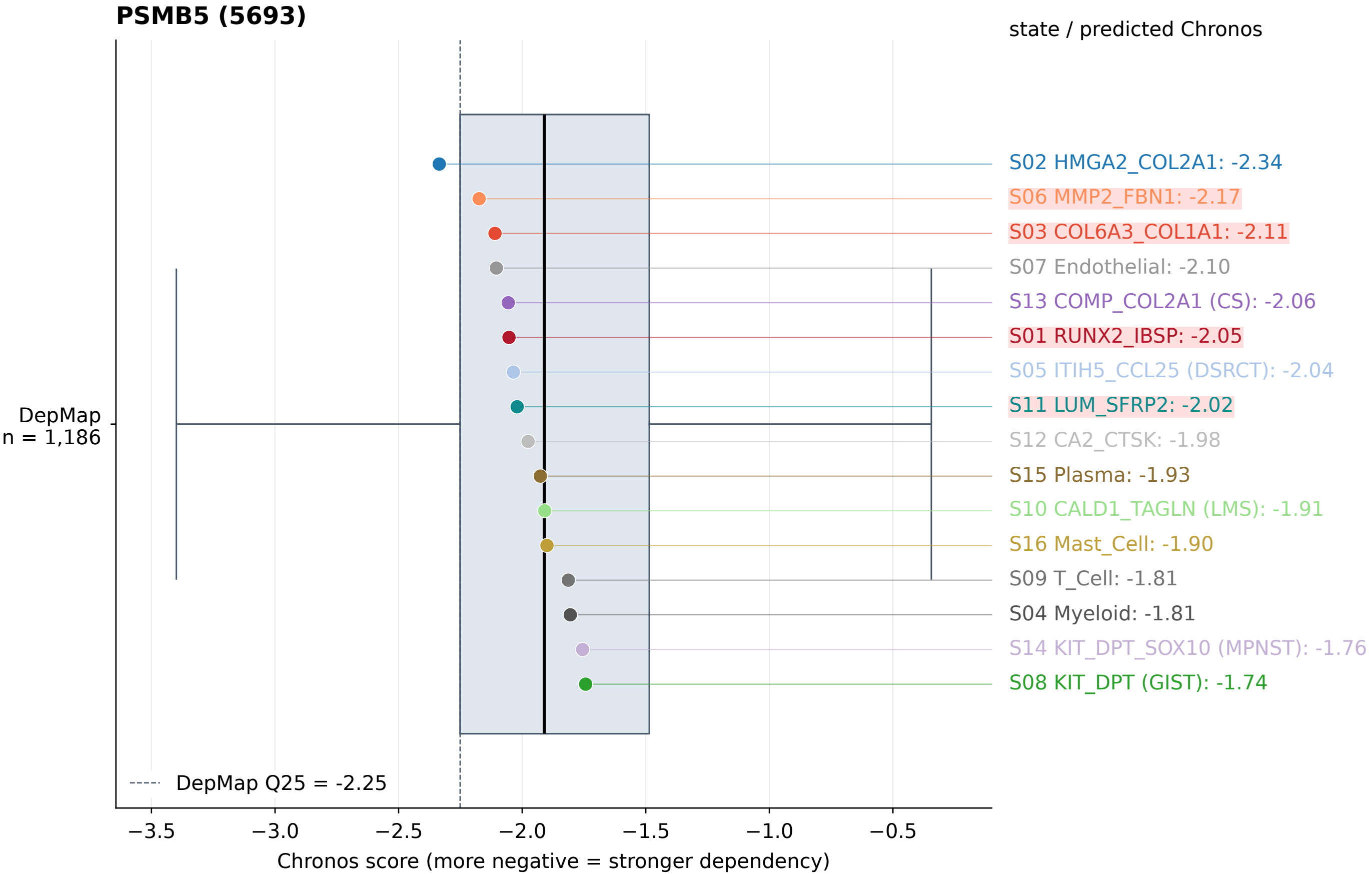

PSMB5 (5693)
state / predicted Chronos
S02 HMGA2_COL2A1: -2.34
S06 MMP2_FBN1: -2.17
S03 COL6A3_COL1A1: -2.11
S07 Endothelial: -2.10
S13 COMP_COL2A1 (CS): -2.06
S01 RUNX2_IBSP: -2.05
S05 ITIH5_CCL25 (DSRCT): -2.04
S11 LUM_SFRP2: -2.02
S12 CA2_CTSK: -1.98
S15 Plasma: -1.93
S10 CALD1_TAGLN (LMS): -1.91
S16 Mast_Cell: -1.90
S09 T_Cell: -1.81
S04 Myeloid: -1.81
S14 KIT_DPT_SOX10 (MPNST): -1.76
S08 KIT_DPT (GIST): -1.74
DepMap
n = 1,186
DepMap Q25 = -2.25
−3.5 −3.0 −2.5 −2.0 −1.5 −1.0 −0.5
Chronos score (more negative = stronger dependency)

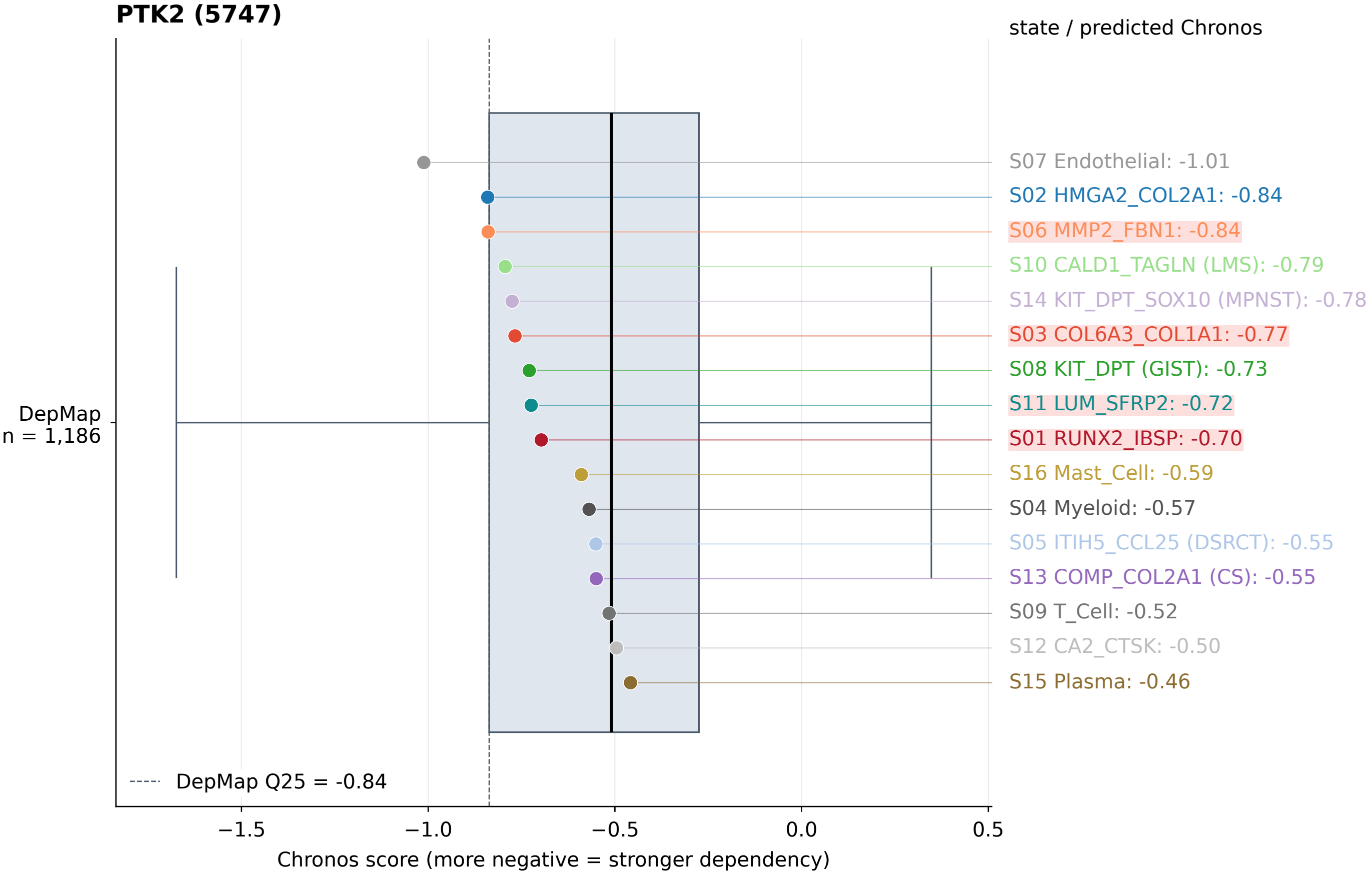

PTK2 (5747)
state / predicted Chronos
S07 Endothelial: -1.01
S02 HMGA2_COL2A1: -0.84
S06 MMP2_FBN1: -0.84
S10 CALD1_TAGLN (LMS): -0.79
S14 KIT_DPT_SOX10 (MPNST): -0.78
S03 COL6A3_COL1A1: -0.77
S08 KIT_DPT (GIST): -0.73
S11 LUM_SFRP2: -0.72
S01 RUNX2_IBSP: -0.70
S16 Mast_Cell: -0.59
S04 Myeloid: -0.57
S05 ITIH5_CCL25 (DSRCT): -0.55
S13 COMP_COL2A1 (CS): -0.55
S09 T_Cell: -0.52
S12 CA2_CTSK: -0.50
S15 Plasma: -0.46
DepMap
n = 1,186
DepMap Q25 = -0.84
−1.5
−1.0
−0.5
0.0
0.5
Chronos score (more negative = stronger dependency)

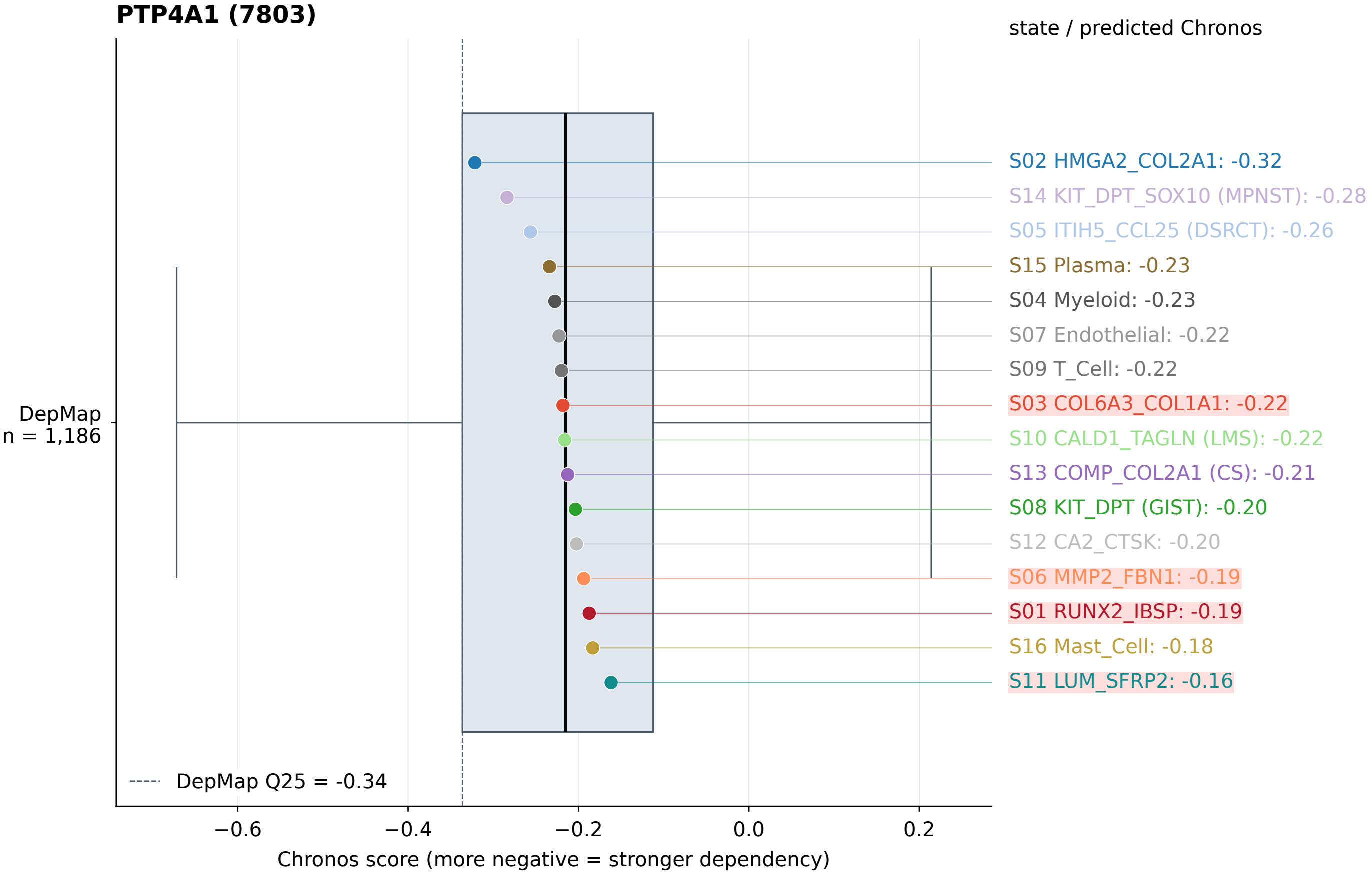

PTP4A1 (7803)
state / predicted Chronos
S02 HMGA2_COL2A1: -0.32
S14 KIT_DPT_SOX10 (MPNST): -0.28
S05 ITIH5_CCL25 (DSRCT): -0.26
S15 Plasma: -0.23
S04 Myeloid: -0.23
S07 Endothelial: -0.22
S09 T_Cell: -0.22
S03 COL6A3_COL1A1: -0.22
S10 CALD1_TAGLN (LMS): -0.22
S13 COMP_COL2A1 (CS): -0.21
S08 KIT_DPT (GIST): -0.20
S12 CA2_CTSK: -0.20
S06 MMP2_FBN1: -0.19
S01 RUNX2_IBSP: -0.19
S16 Mast_Cell: -0.18
S11 LUM_SFRP2: -0.16
DepMap
n = 1,186
DepMap Q25 = -0.34
−0.6 −0.4 −0.2 0.0 0.2
Chronos score (more negative = stronger dependency)

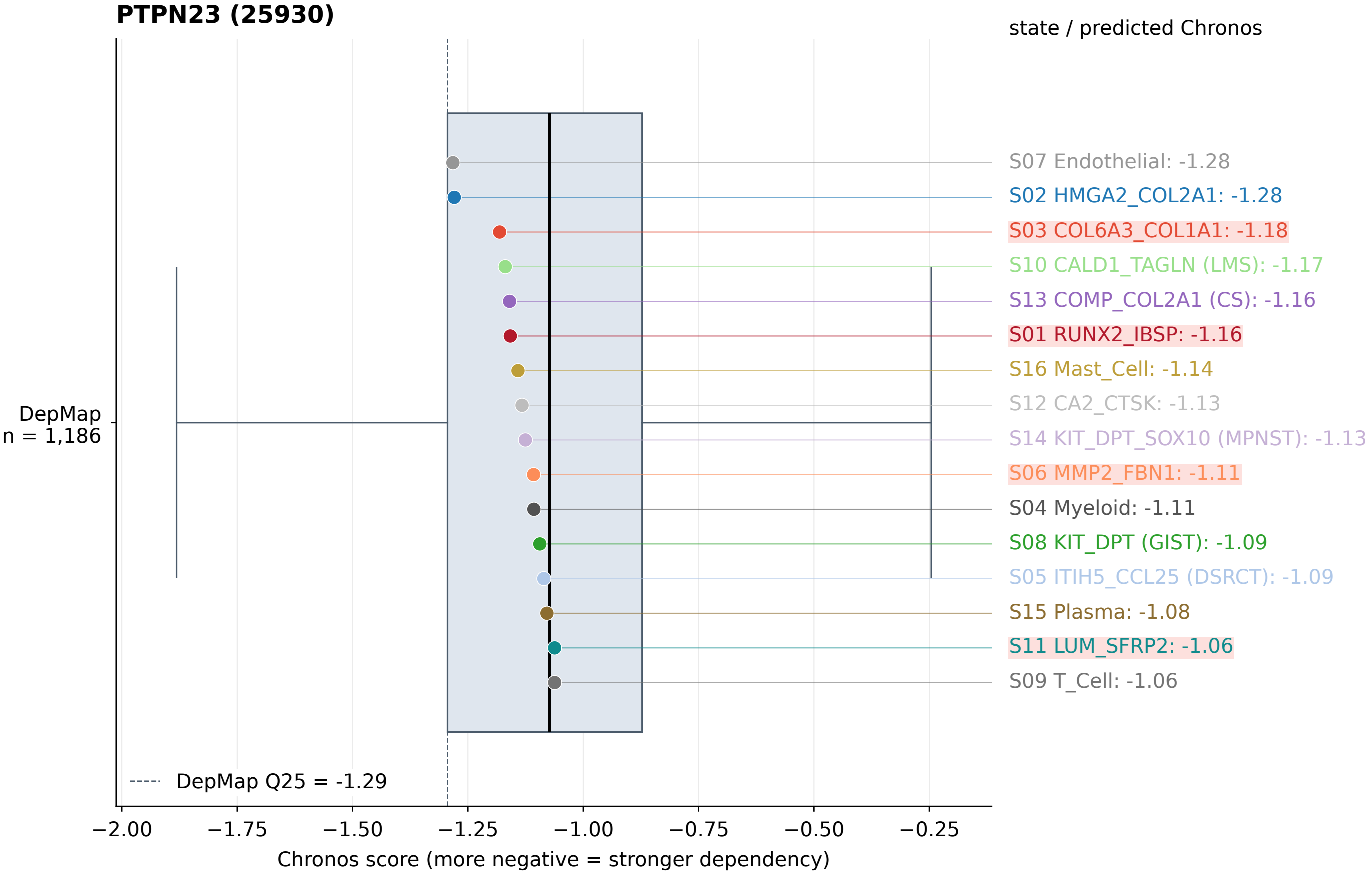

PTPN23 (25930)
state / predicted Chronos
S07 Endothelial: -1.28
S02 HMGA2_COL2A1: -1.28
S03 COL6A3_COL1A1: -1.18
S10 CALD1_TAGLN (LMS): -1.17
S13 COMP_COL2A1 (CS): -1.16
S01 RUNX2_IBSP: -1.16
S16 Mast_Cell: -1.14
S12 CA2_CTSK: -1.13
S14 KIT_DPT_SOX10 (MPNST): -1.13
S06 MMP2_FBN1: -1.11
S04 Myeloid: -1.11
S08 KIT_DPT (GIST): -1.09
S05 ITIH5_CCL25 (DSRCT): -1.09
S15 Plasma: -1.08
S11 LUM_SFRP2: -1.06
S09 T_Cell: -1.06
DepMap
n = 1,186
DepMap Q25 = -1.29
−2.00 −1.75 −1.50 −1.25 −1.00 −0.75 −0.50 −0.25
Chronos score (more negative = stronger dependency)

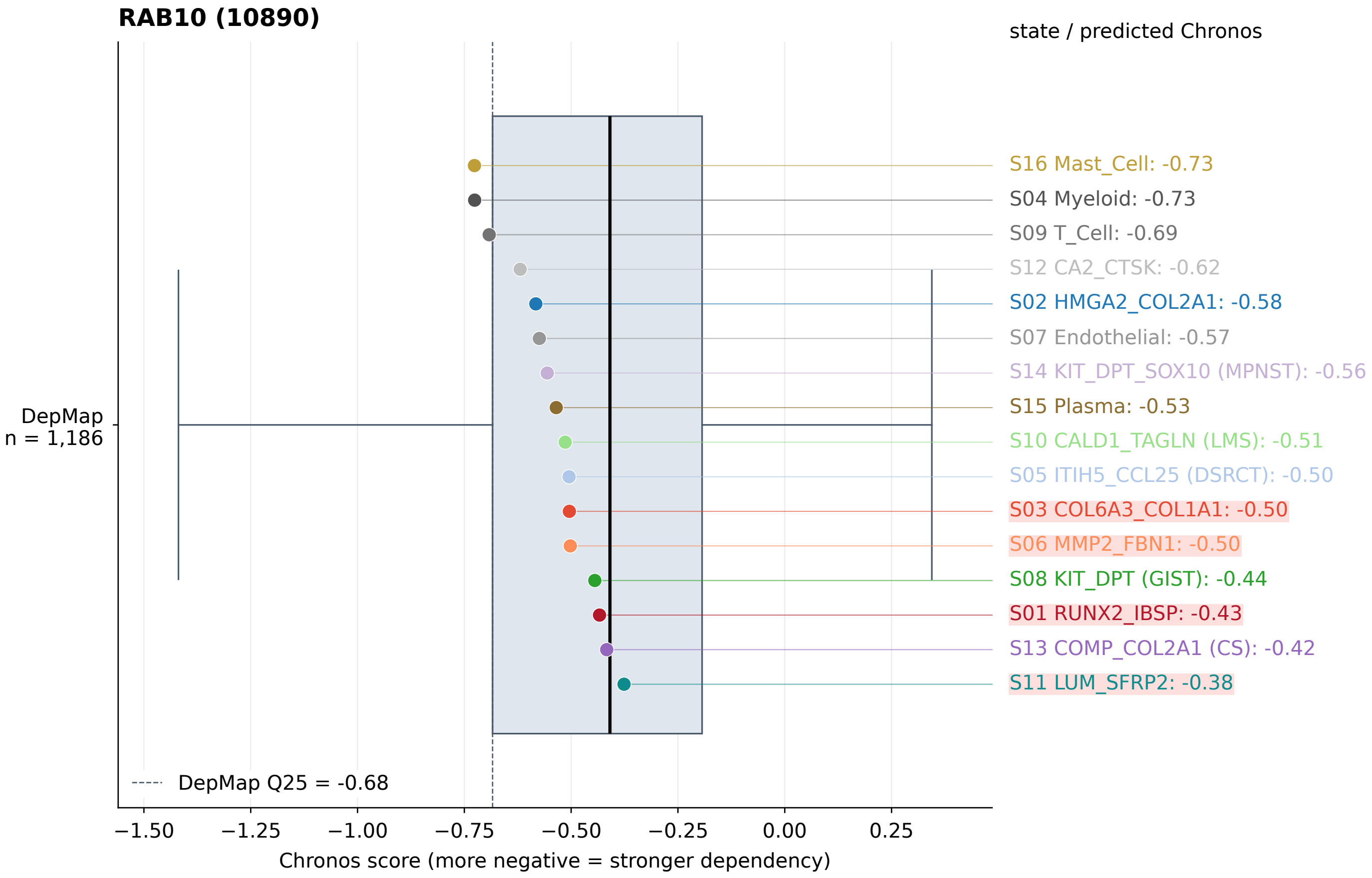

RAB10 (10890)
state / predicted Chronos
S16 Mast_Cell: -0.73
S04 Myeloid: -0.73
S09 T_Cell: -0.69
S12 CA2_CTSK: -0.62
S02 HMGA2_COL2A1: -0.58
S07 Endothelial: -0.57
S14 KIT_DPT_SOX10 (MPNST): -0.56
S15 Plasma: -0.53
S10 CALD1_TAGLN (LMS): -0.51
S05 ITIH5_CCL25 (DSRCT): -0.50
S03 COL6A3_COL1A1: -0.50
S06 MMP2_FBN1: -0.50
S08 KIT_DPT (GIST): -0.44
S01 RUNX2_IBSP: -0.43
S13 COMP_COL2A1 (CS): -0.42
S11 LUM_SFRP2: -0.38
DepMap
n = 1,186
DepMap Q25 = -0.68
−1.50 −1.25 −1.00 −0.75 −0.50 −0.25 0.00 0.25
Chronos score (more negative = stronger dependency)

### RAB6A (5870)

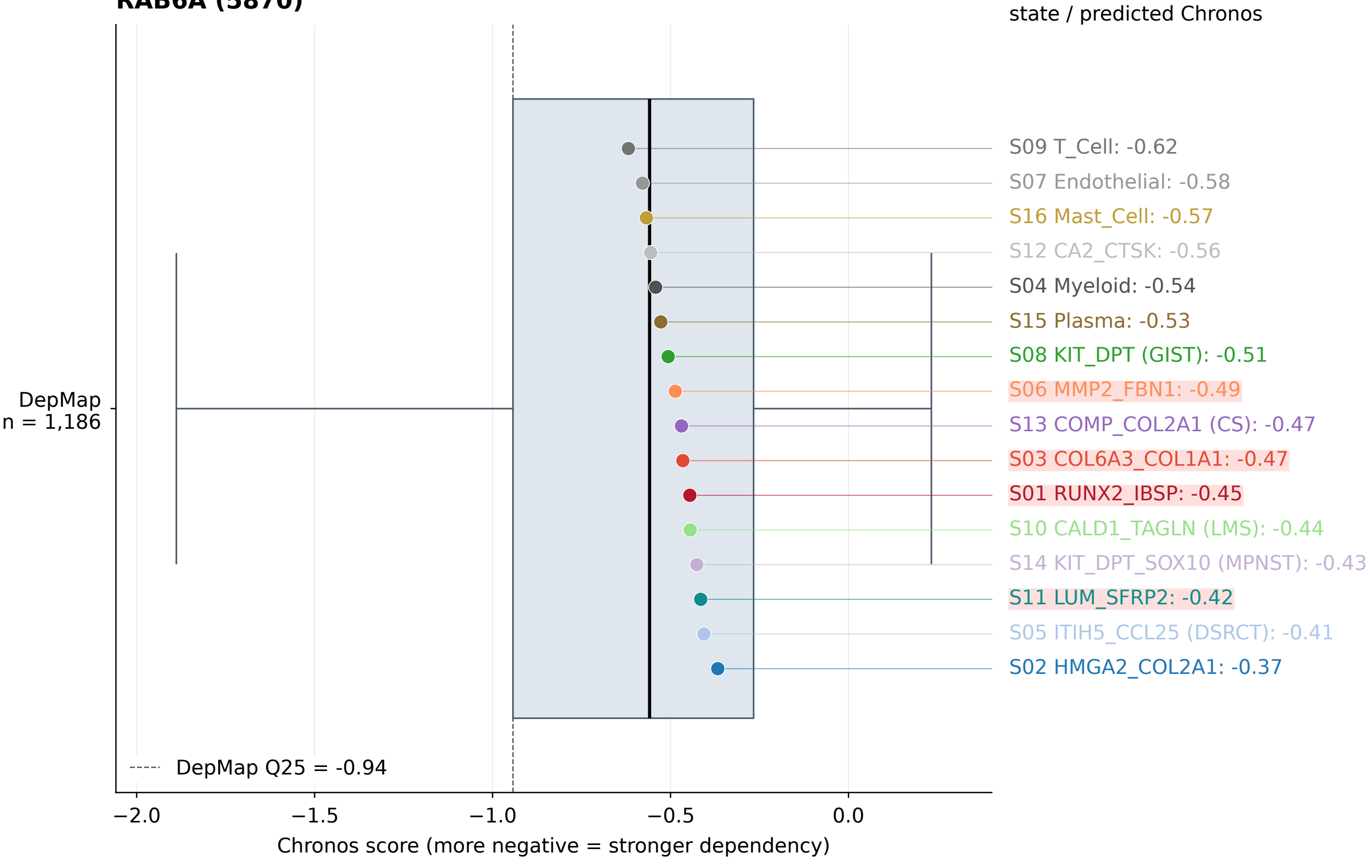

state / predicted Chronos
S09 T_Cell: -0.62
S07 Endothelial: -0.58
S16 Mast_Cell: -0.57
S12 CA2_CTSK: -0.56
S04 Myeloid: -0.54
S15 Plasma: -0.53
S08 KIT_DPT (GIST): -0.51
S06 MMP2_FBN1: -0.49
S13 COMP_COL2A1 (CS): -0.47
S03 COL6A3_COL1A1: -0.47
S01 RUNX2_IBSP: -0.45
S10 CALD1_TAGLN (LMS): -0.44
S14 KIT_DPT_SOX10 (MPNST): -0.43
S11 LUM_SFRP2: -0.42
S05 ITIH5_CCL25 (DSRCT): -0.41
S02 HMGA2_COL2A1: -0.37
DepMap
n = 1,186
DepMap Q25 = -0.94
−2.0
−1.5
−1.0
−0.5
0.0
Chronos score (more negative = stronger dependency)

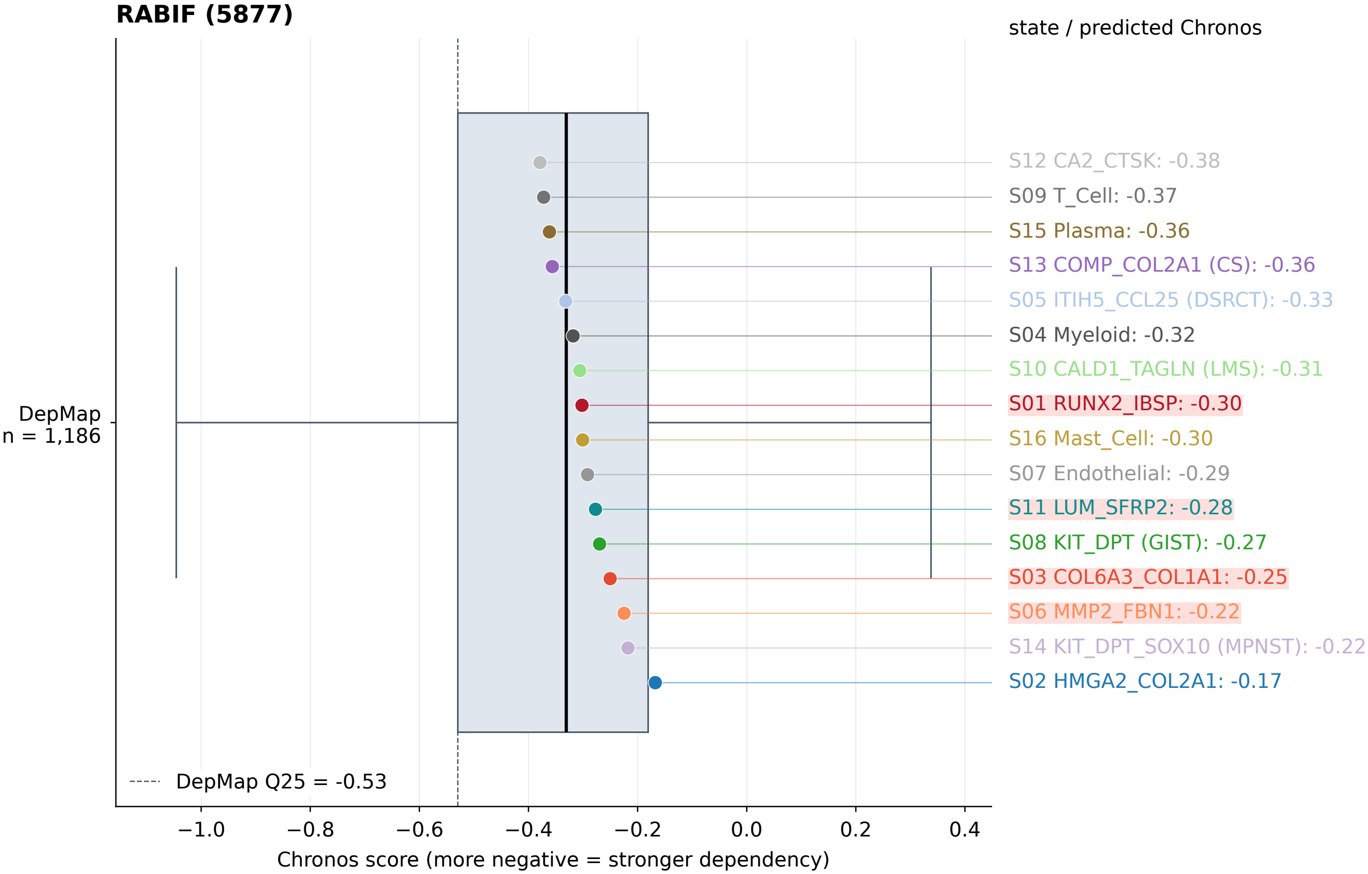

RABIF (5877)
state / predicted Chronos
S12 CA2_CTSK: -0.38
S09 T_Cell: -0.37
S15 Plasma: -0.36
S13 COMP_COL2A1 (CS): -0.36
S05 ITIH5_CCL25 (DSRCT): -0.33
S04 Myeloid: -0.32
S10 CALD1_TAGLN (LMS): -0.31
S01 RUNX2_IBSP: -0.30
S16 Mast_Cell: -0.30
S07 Endothelial: -0.29
S11 LUM_SFRP2: -0.28
S08 KIT_DPT (GIST): -0.27
S03 COL6A3_COL1A1: -0.25
S06 MMP2_FBN1: -0.22
S14 KIT_DPT_SOX10 (MPNST): -0.22
S02 HMGA2_COL2A1: -0.17
DepMap
n = 1,186
DepMap Q25 = -0.53
−1.0 −0.8 −0.6 −0.4 −0.2 0.0 0.2 0.4
Chronos score (more negative = stronger dependency)

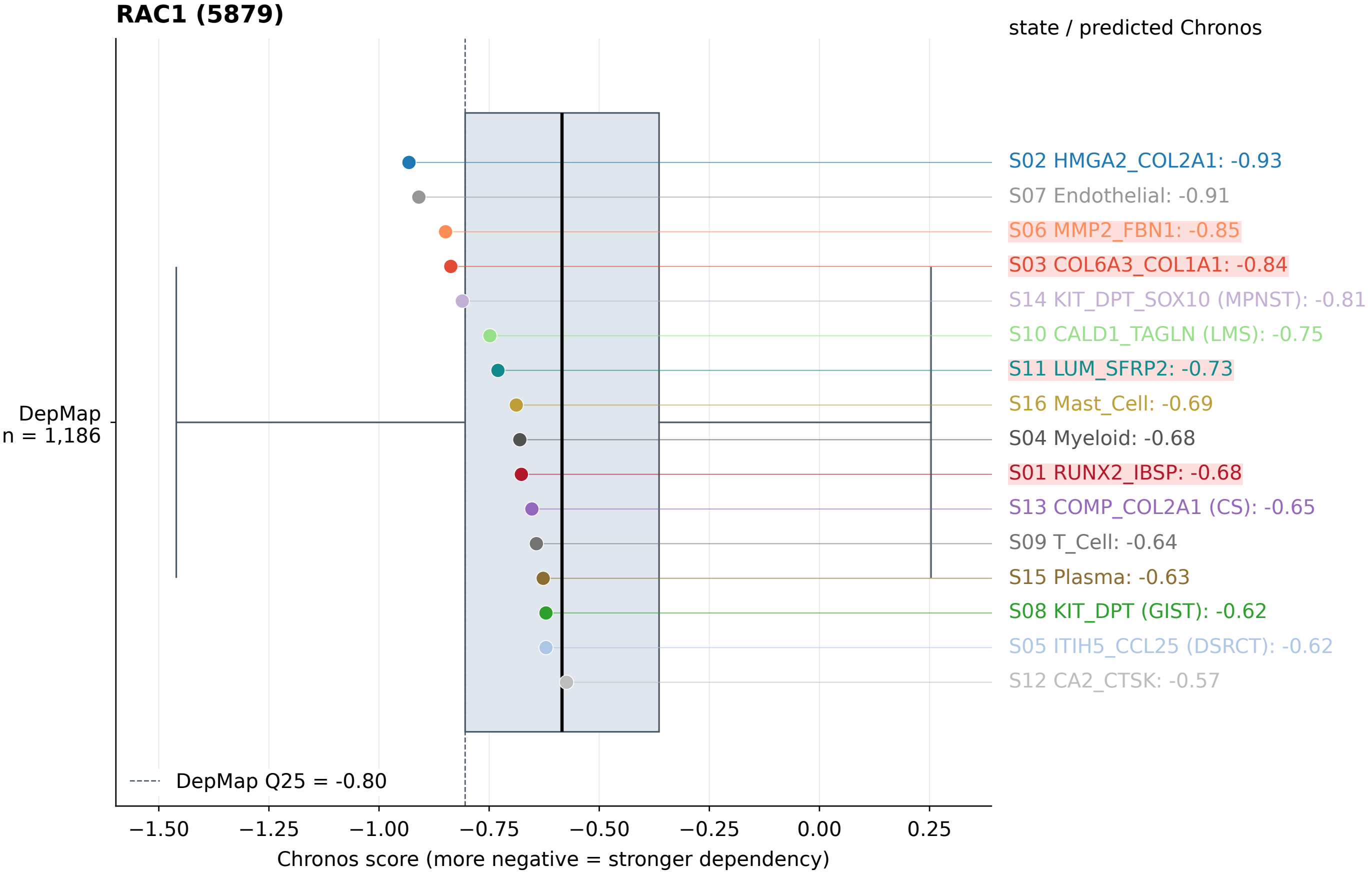

RAC1 (5879)
state / predicted Chronos
S02 HMGA2_COL2A1: -0.93
S07 Endothelial: -0.91
S06 MMP2_FBN1: -0.85
S03 COL6A3_COL1A1: -0.84
S14 KIT_DPT_SOX10 (MPNST): -0.81
S10 CALD1_TAGLN (LMS): -0.75
S11 LUM_SFRP2: -0.73
S16 Mast_Cell: -0.69
S04 Myeloid: -0.68
S01 RUNX2_IBSP: -0.68
S13 COMP_COL2A1 (CS): -0.65
S09 T_Cell: -0.64
S15 Plasma: -0.63
S08 KIT_DPT (GIST): -0.62
S05 ITIH5_CCL25 (DSRCT): -0.62
S12 CA2_CTSK: -0.57
DepMap
n = 1,186
DepMap Q25 = -0.80
−1.50 −1.25 −1.00 −0.75 −0.50 −0.25 0.00 0.25
Chronos score (more negative = stronger dependency)

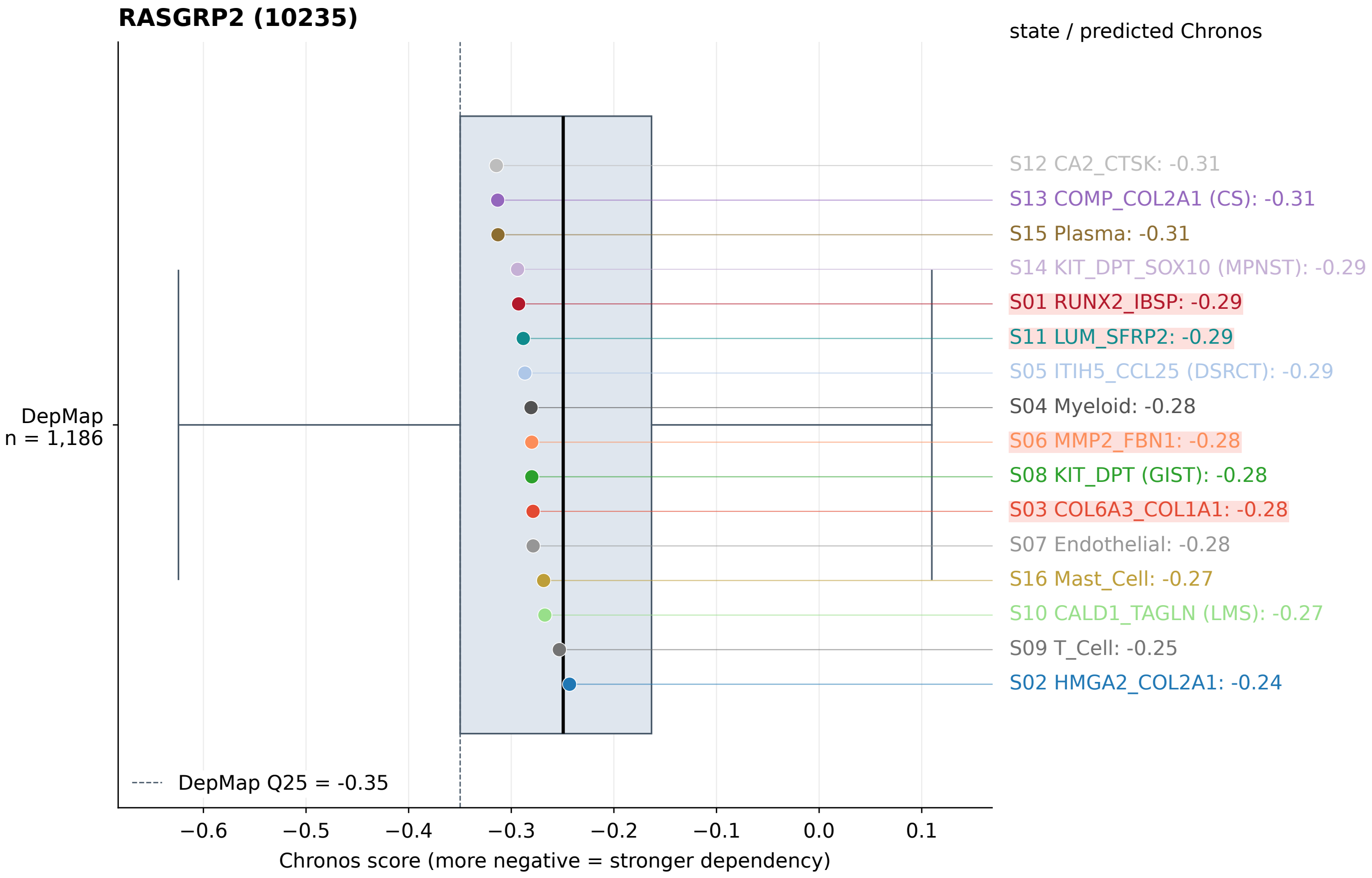

RASGRP2 (10235)
state / predicted Chronos
S12 CA2_CTSK: -0.31
S13 COMP_COL2A1 (CS): -0.31
S15 Plasma: -0.31
S14 KIT_DPT_SOX10 (MPNST): -0.29
S01 RUNX2_IBSP: -0.29
S11 LUM_SFRP2: -0.29
S05 ITIH5_CCL25 (DSRCT): -0.29
S04 Myeloid: -0.28
S06 MMP2_FBN1: -0.28
S08 KIT_DPT (GIST): -0.28
S03 COL6A3_COL1A1: -0.28
S07 Endothelial: -0.28
S16 Mast_Cell: -0.27
S10 CALD1_TAGLN (LMS): -0.27
S09 T_Cell: -0.25
S02 HMGA2_COL2A1: -0.24
DepMap
n = 1,186
DepMap Q25 = -0.35
−0.6 −0.5 −0.4 −0.3 −0.2 −0.1 0.0 0.1
Chronos score (more negative = stronger dependency)

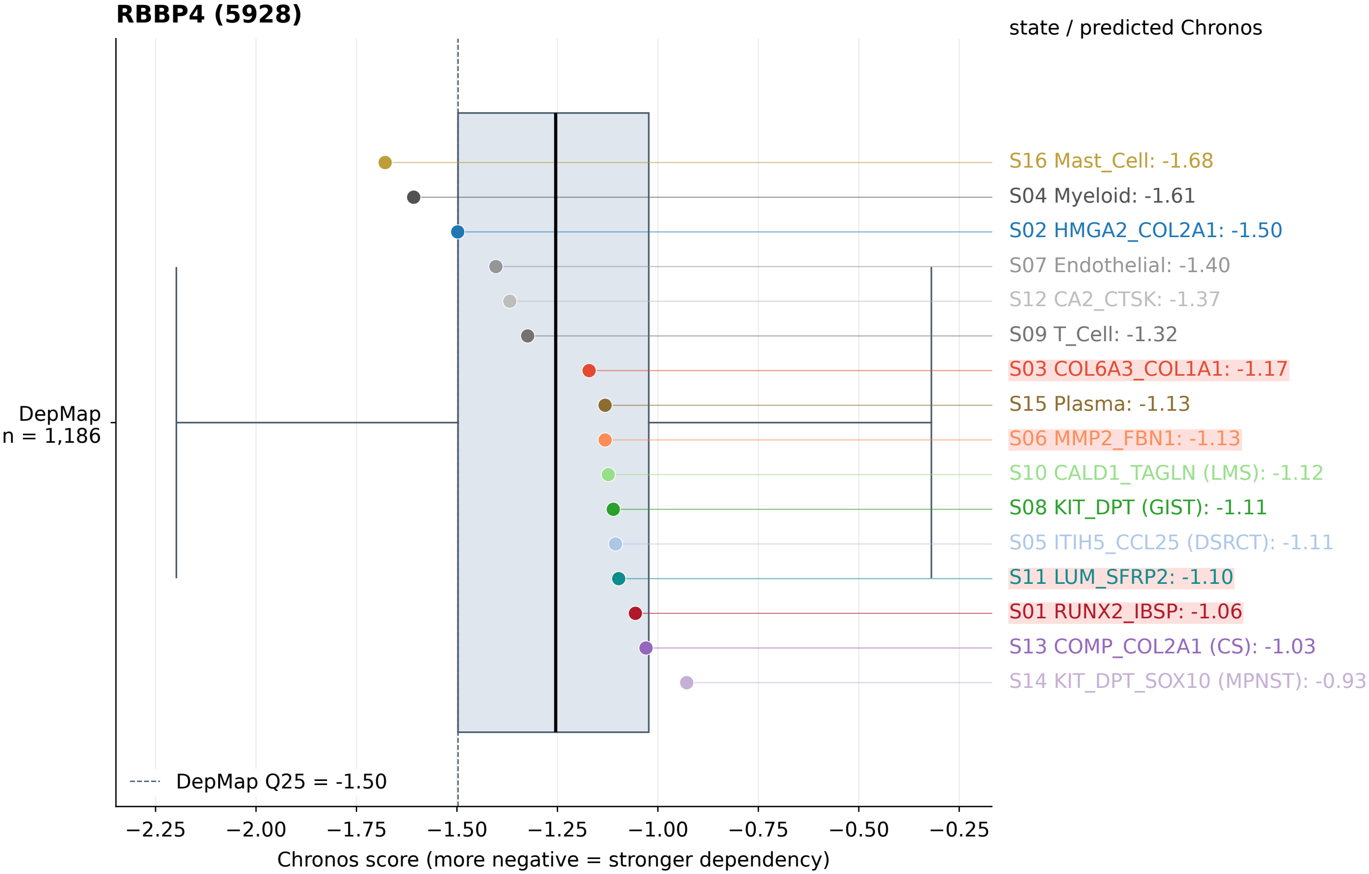

RBBP4 (5928)
state / predicted Chronos
S16 Mast_Cell: -1.68
S04 Myeloid: -1.61
S02 HMGA2_COL2A1: -1.50
S07 Endothelial: -1.40
S12 CA2_CTSK: -1.37
S09 T_Cell: -1.32
S03 COL6A3_COL1A1: -1.17
S15 Plasma: -1.13
S06 MMP2_FBN1: -1.13
S10 CALD1_TAGLN (LMS): -1.12
S08 KIT_DPT (GIST): -1.11
S05 ITIH5_CCL25 (DSRCT): -1.11
S11 LUM_SFRP2: -1.10
S01 RUNX2_IBSP: -1.06
S13 COMP_COL2A1 (CS): -1.03
S14 KIT_DPT_SOX10 (MPNST): -0.93
DepMap
n = 1,186
DepMap Q25 = -1.50
−2.25 −2.00 −1.75 −1.50 −1.25 −1.00 −0.75 −0.50 −0.25
Chronos score (more negative = stronger dependency)

### RFK (55312)

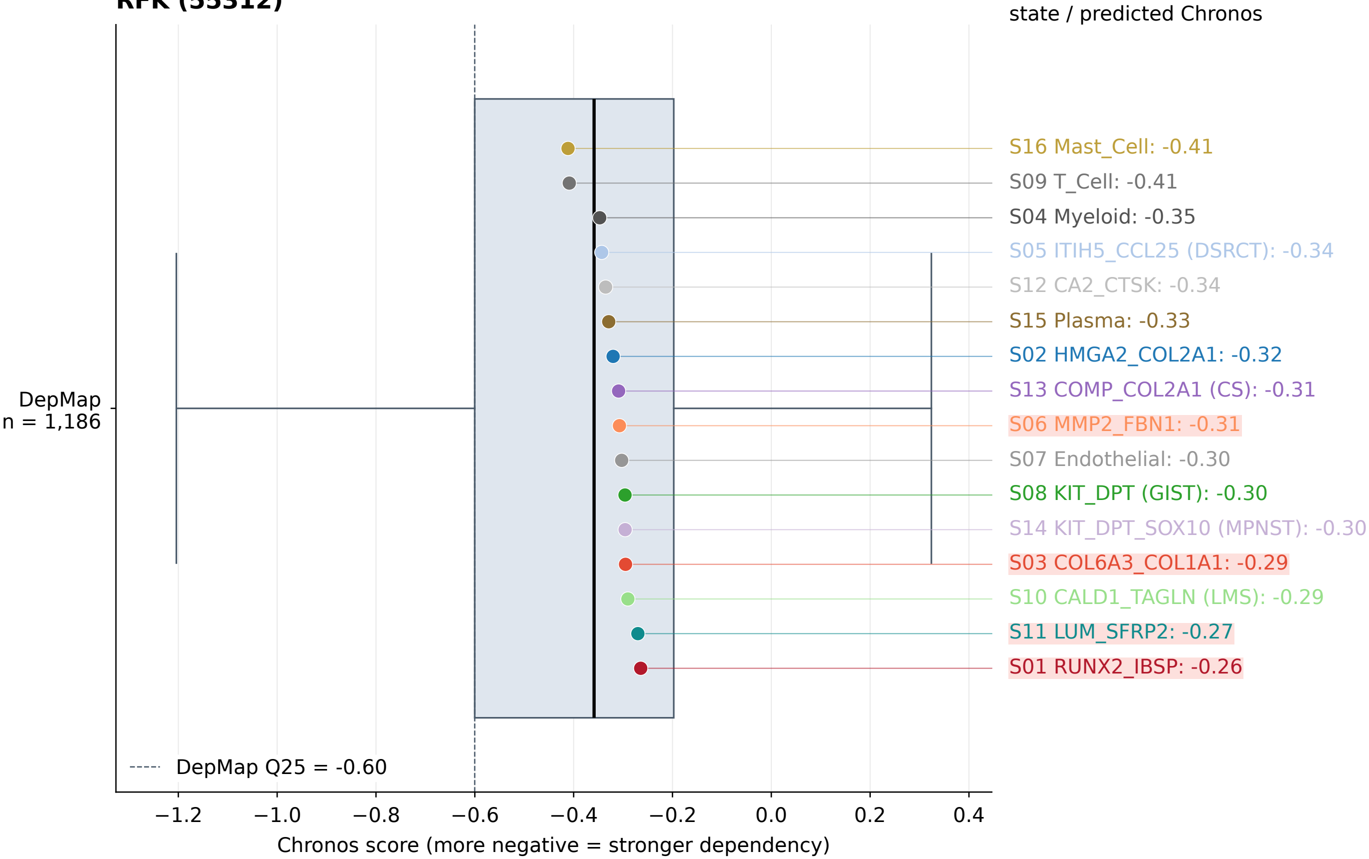


state / predicted Chronos
S16 Mast_Cell: -0.41
S09 T_Cell: -0.41
S04 Myeloid: -0.35
S05 ITIH5_CCL25 (DSRCT): -0.34
S12 CA2_CTSK: -0.34
S15 Plasma: -0.33
S02 HMGA2_COL2A1: -0.32
S13 COMP_COL2A1 (CS): -0.31
S06 MMP2_FBN1: -0.31
S07 Endothelial: -0.30
S08 KIT_DPT (GIST): -0.30
S14 KIT_DPT_SOX10 (MPNST): -0.30
S03 COL6A3_COL1A1: -0.29
S10 CALD1_TAGLN (LMS): -0.29
S11 LUM_SFRP2: -0.27
S01 RUNX2_IBSP: -0.26
DepMap
n = 1,186
DepMap Q25 = -0.60
−1.2 −1.0 −0.8 −0.6 −0.4 −0.2 0.0 0.2 0.4
Chronos score (more negative = stronger dependency)

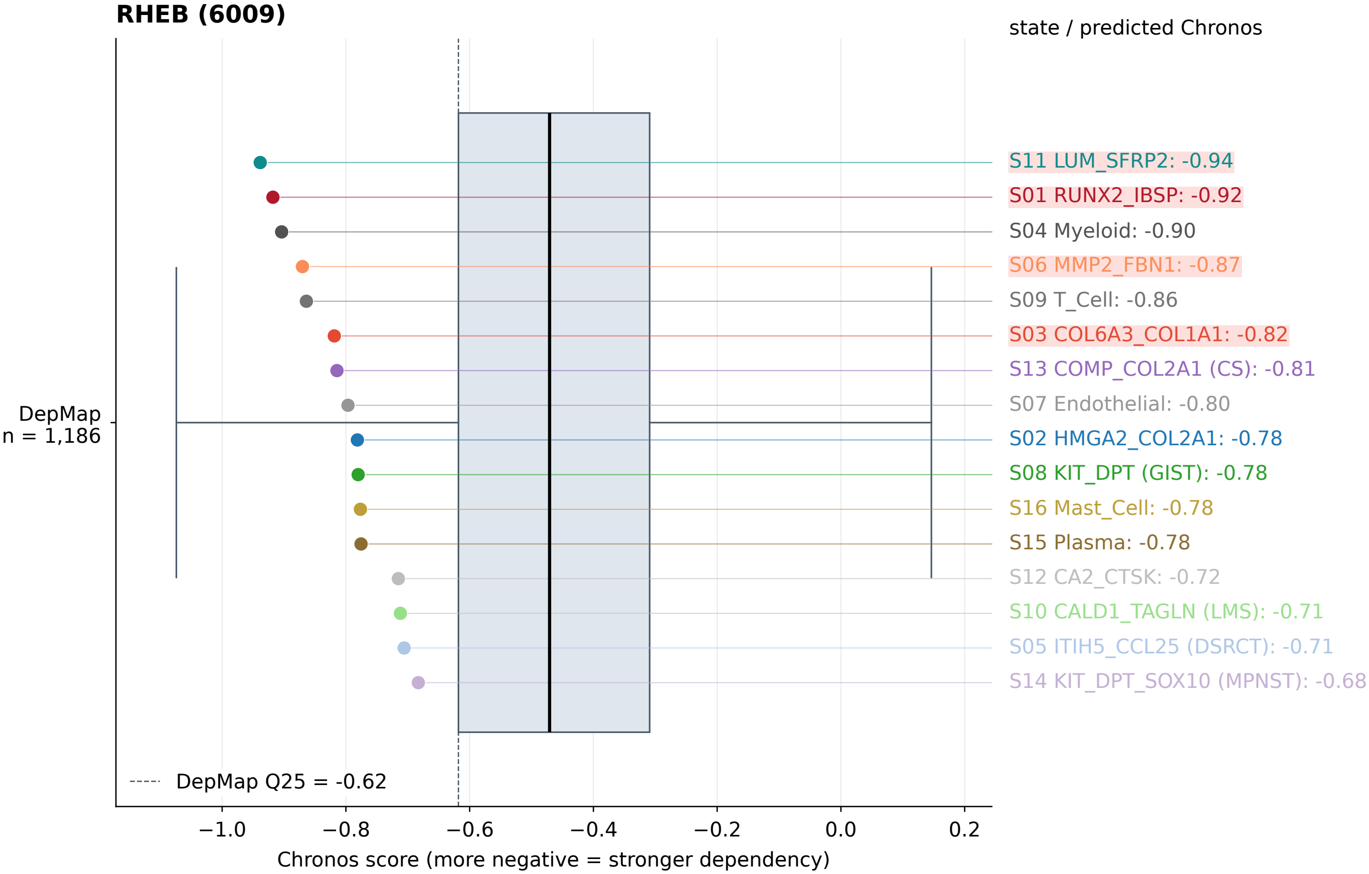

RHEB (6009)
state / predicted Chronos
S11 LUM_SFRP2: -0.94
S01 RUNX2_IBSP: -0.92
S04 Myeloid: -0.90
S06 MMP2_FBN1: -0.87
S09 T_Cell: -0.86
S03 COL6A3_COL1A1: -0.82
S13 COMP_COL2A1 (CS): -0.81
S07 Endothelial: -0.80
S02 HMGA2_COL2A1: -0.78
S08 KIT_DPT (GIST): -0.78
S16 Mast_Cell: -0.78
S15 Plasma: -0.78
S12 CA2_CTSK: -0.72
S10 CALD1_TAGLN (LMS): -0.71
S05 ITIH5_CCL25 (DSRCT): -0.71
S14 KIT_DPT_SOX10 (MPNST): -0.68
DepMap
n = 1,186
DepMap Q25 = -0.62
−1.0 −0.8 −0.6 −0.4 −0.2 0.0 0.2
Chronos score (more negative = stronger dependency)

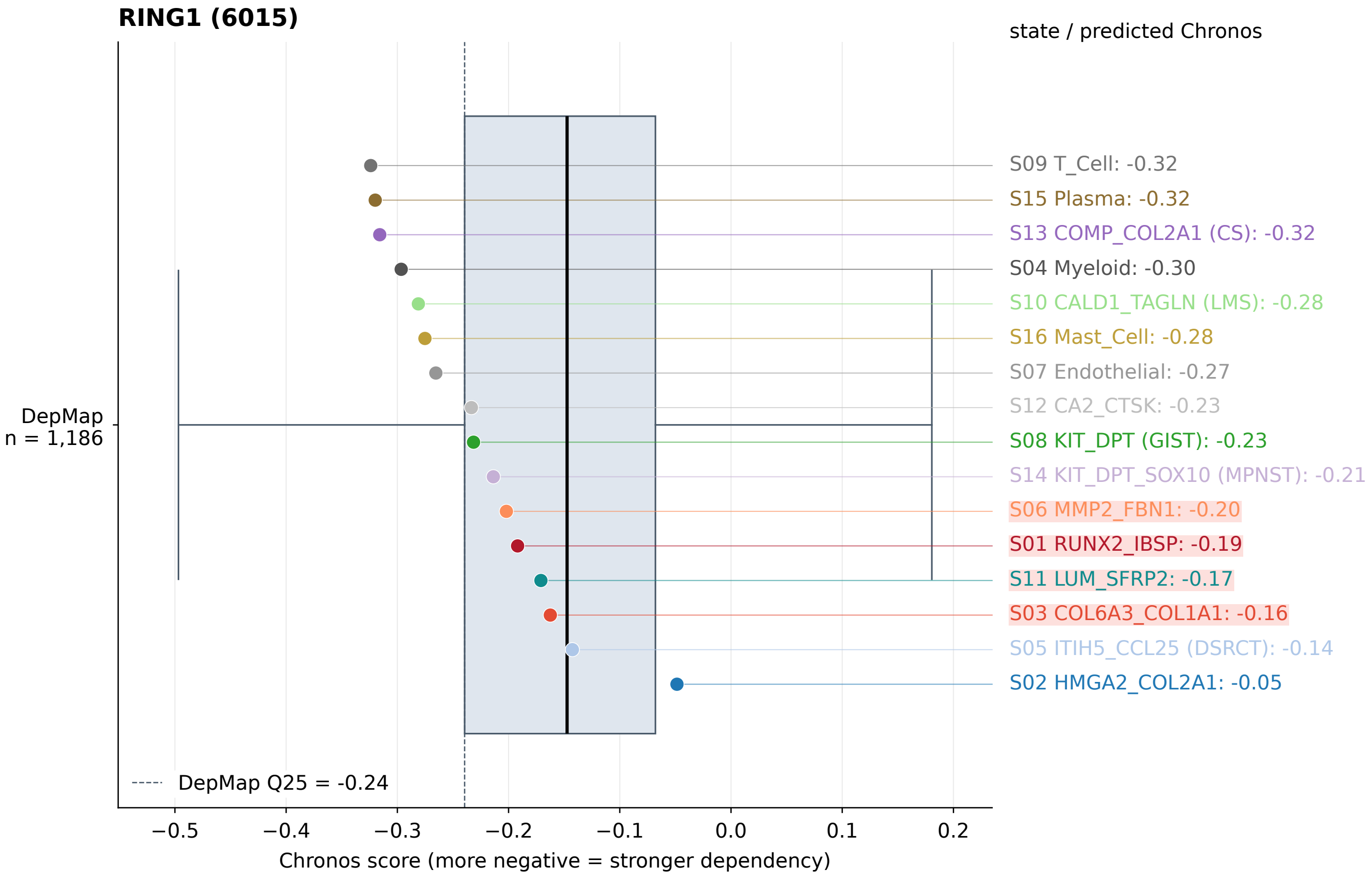

RING1 (6015)
state / predicted Chronos
S09 T_Cell: -0.32
S15 Plasma: -0.32
S13 COMP_COL2A1 (CS): -0.32
S04 Myeloid: -0.30
S10 CALD1_TAGLN (LMS): -0.28
S16 Mast_Cell: -0.28
S07 Endothelial: -0.27
S12 CA2_CTSK: -0.23
S08 KIT_DPT (GIST): -0.23
S14 KIT_DPT_SOX10 (MPNST): -0.21
S06 MMP2_FBN1: -0.20
S01 RUNX2_IBSP: -0.19
S11 LUM_SFRP2: -0.17
S03 COL6A3_COL1A1: -0.16
S05 ITIH5_CCL25 (DSRCT): -0.14
S02 HMGA2_COL2A1: -0.05
DepMap
n = 1,186
DepMap Q25 = -0.24
−0.5 −0.4 −0.3 −0.2 −0.1 0.0 0.1 0.2
Chronos score (more negative = stronger dependency)

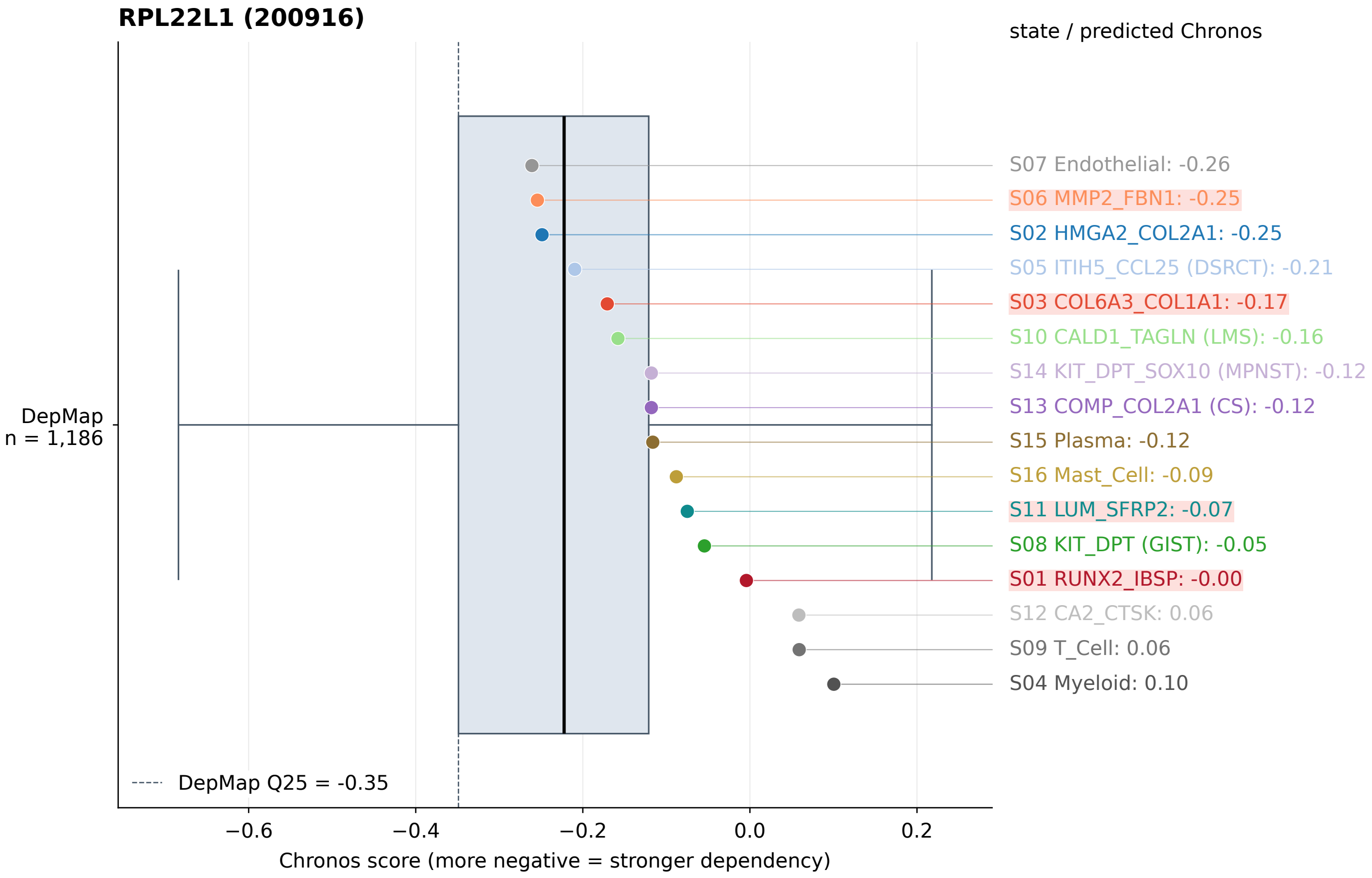

RPL22L1 (200916)
state / predicted Chronos
S07 Endothelial: -0.26
S06 MMP2_FBN1: -0.25
S02 HMGA2_COL2A1: -0.25
S05 ITIH5_CCL25 (DSRCT): -0.21
S03 COL6A3_COL1A1: -0.17
S10 CALD1_TAGLN (LMS): -0.16
S14 KIT_DPT_SOX10 (MPNST): -0.12
S13 COMP_COL2A1 (CS): -0.12
S15 Plasma: -0.12
S16 Mast_Cell: -0.09
S11 LUM_SFRP2: -0.07
S08 KIT_DPT (GIST): -0.05
S01 RUNX2_IBSP: -0.00
S12 CA2_CTSK: 0.06
S09 T_Cell: 0.06
S04 Myeloid: 0.10
DepMap
n = 1,186
DepMap Q25 = -0.35
−0.6
−0.4
−0.2
0.0
0.2
Chronos score (more negative = stronger dependency)

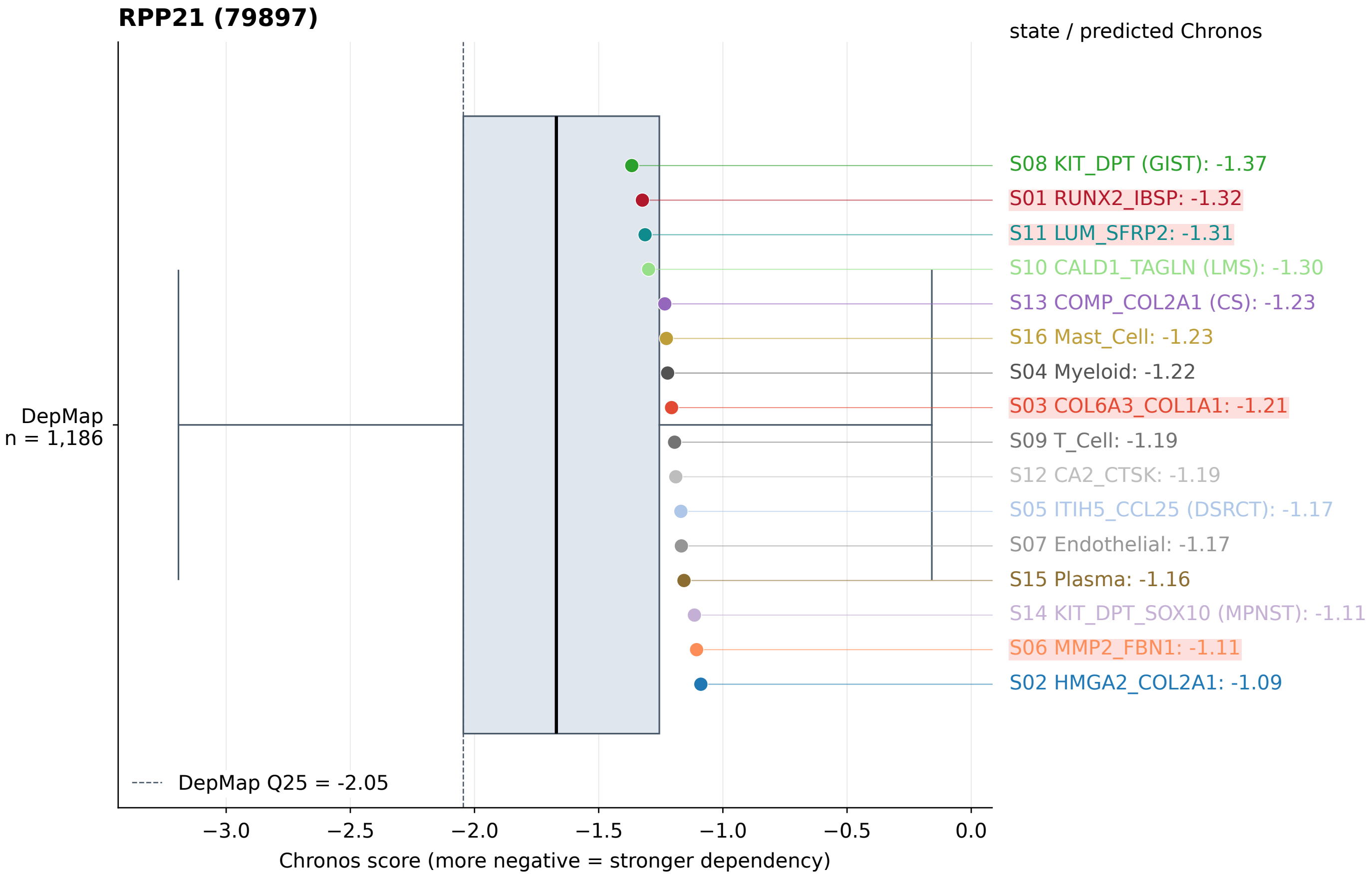

RPP21 (79897)
state / predicted Chronos
S08 KIT_DPT (GIST): -1.37
S01 RUNX2_IBSP: -1.32
S11 LUM_SFRP2: -1.31
S10 CALD1_TAGLN (LMS): -1.30
S13 COMP_COL2A1 (CS): -1.23
S16 Mast_Cell: -1.23
S04 Myeloid: -1.22
S03 COL6A3_COL1A1: -1.21
S09 T_Cell: -1.19
S12 CA2_CTSK: -1.19
S05 ITIH5_CCL25 (DSRCT): -1.17
S07 Endothelial: -1.17
S15 Plasma: -1.16
S14 KIT_DPT_SOX10 (MPNST): -1.11
S06 MMP2_FBN1: -1.11
S02 HMGA2_COL2A1: -1.09
DepMap
n = 1,186
DepMap Q25 = -2.05
−3.0
−2.5
−2.0
−1.5
−1.0
−0.5
0.0
Chronos score (more negative = stronger dependency)

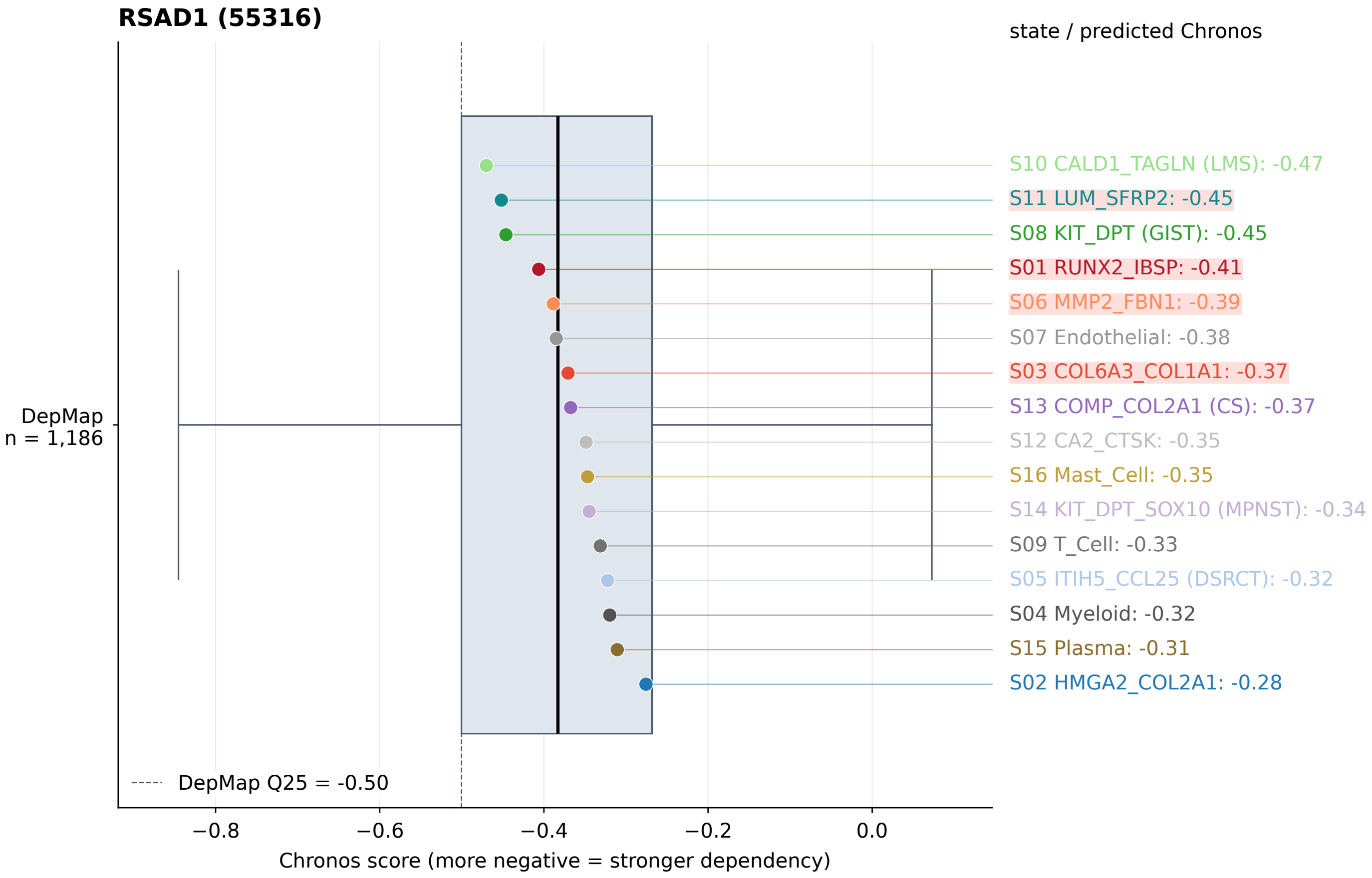

RSAD1 (55316)
state / predicted Chronos
S10 CALD1_TAGLN (LMS): -0.47
S11 LUM_SFRP2: -0.45
S08 KIT_DPT (GIST): -0.45
S01 RUNX2_IBSP: -0.41
S06 MMP2_FBN1: -0.39
S07 Endothelial: -0.38
S03 COL6A3_COL1A1: -0.37
S13 COMP_COL2A1 (CS): -0.37
S12 CA2_CTSK: -0.35
S16 Mast_Cell: -0.35
S14 KIT_DPT_SOX10 (MPNST): -0.34
S09 T_Cell: -0.33
S05 ITIH5_CCL25 (DSRCT): -0.32
S04 Myeloid: -0.32
S15 Plasma: -0.31
S02 HMGA2_COL2A1: -0.28
DepMap
n = 1,186
DepMap Q25 = -0.50
−0.8
−0.6
−0.4
−0.2
0.0
Chronos score (more negative = stronger dependency)

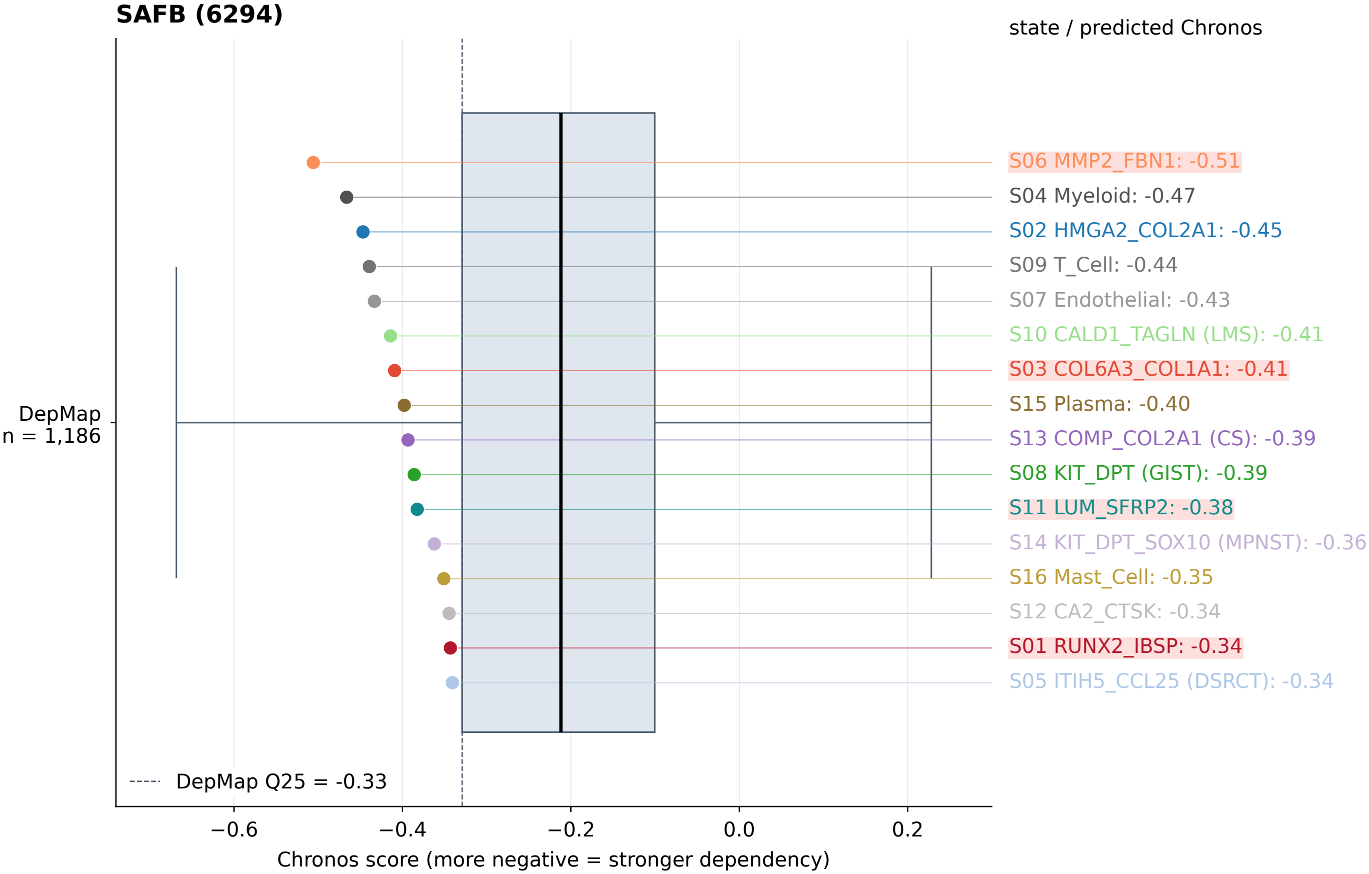

SAFB (6294)
state / predicted Chronos
S06 MMP2_FBN1: -0.51
S04 Myeloid: -0.47
S02 HMGA2_COL2A1: -0.45
S09 T_Cell: -0.44
S07 Endothelial: -0.43
S10 CALD1_TAGLN (LMS): -0.41
S03 COL6A3_COL1A1: -0.41
S15 Plasma: -0.40
S13 COMP_COL2A1 (CS): -0.39
S08 KIT_DPT (GIST): -0.39
S11 LUM_SFRP2: -0.38
S14 KIT_DPT_SOX10 (MPNST): -0.36
S16 Mast_Cell: -0.35
S12 CA2_CTSK: -0.34
S01 RUNX2_IBSP: -0.34
S05 ITIH5_CCL25 (DSRCT): -0.34
DepMap
n = 1,186
DepMap Q25 = -0.33
−0.6
−0.4
−0.2
0.0
0.2
Chronos score (more negative = stronger dependency)

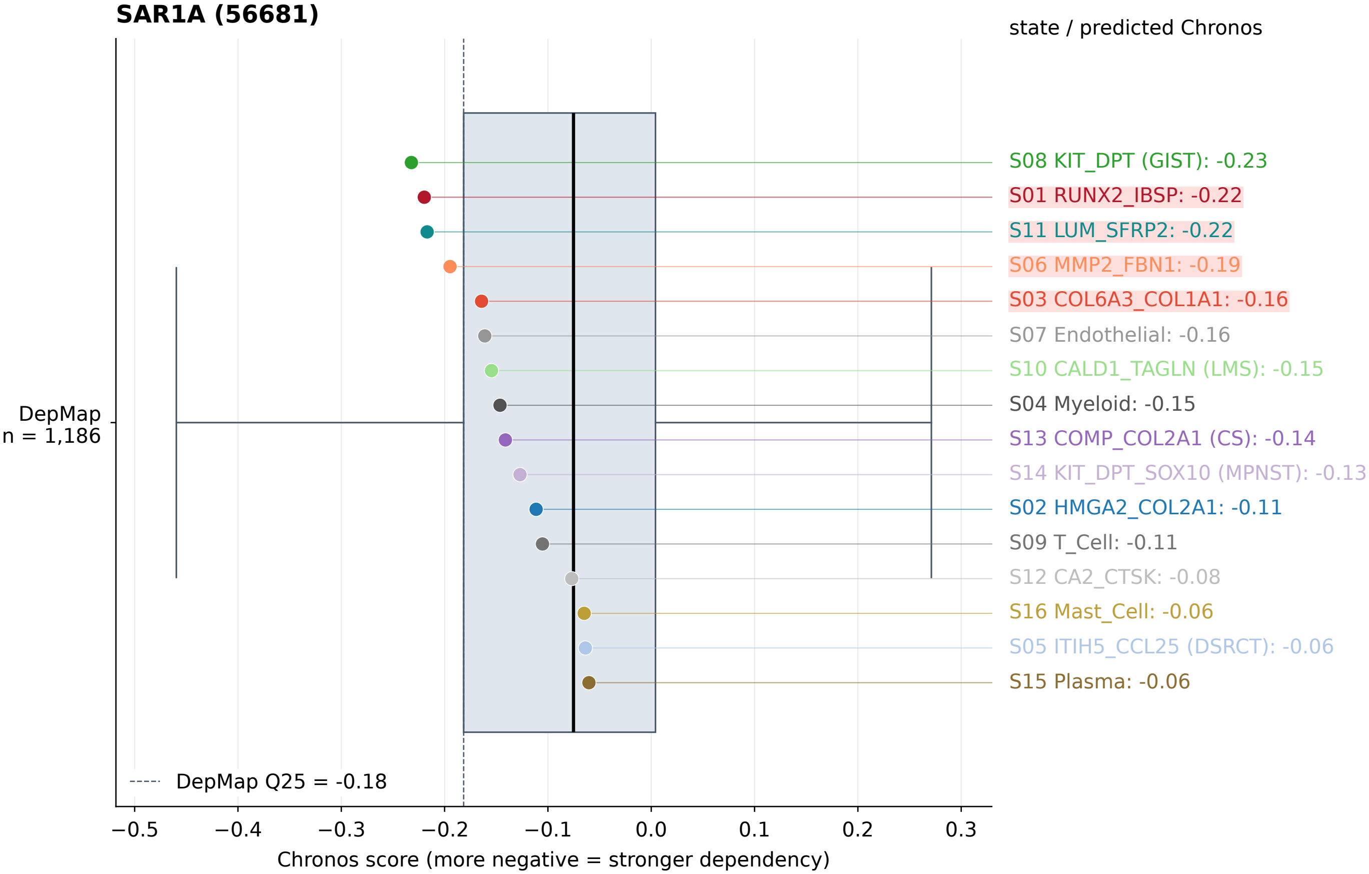

SAR1A (56681)
state / predicted Chronos
S08 KIT_DPT (GIST): -0.23
S01 RUNX2_IBSP: -0.22
S11 LUM_SFRP2: -0.22
S06 MMP2_FBN1: -0.19
S03 COL6A3_COL1A1: -0.16
S07 Endothelial: -0.16
S10 CALD1_TAGLN (LMS): -0.15
S04 Myeloid: -0.15
S13 COMP_COL2A1 (CS): -0.14
S14 KIT_DPT_SOX10 (MPNST): -0.13
S02 HMGA2_COL2A1: -0.11
S09 T_Cell: -0.11
S12 CA2_CTSK: -0.08
S16 Mast_Cell: -0.06
S05 ITIH5_CCL25 (DSRCT): -0.06
S15 Plasma: -0.06
DepMap
n = 1,186
DepMap Q25 = -0.18
−0.5 −0.4 −0.3 −0.2 −0.1 0.0 0.1 0.2 0.3
Chronos score (more negative = stronger dependency)

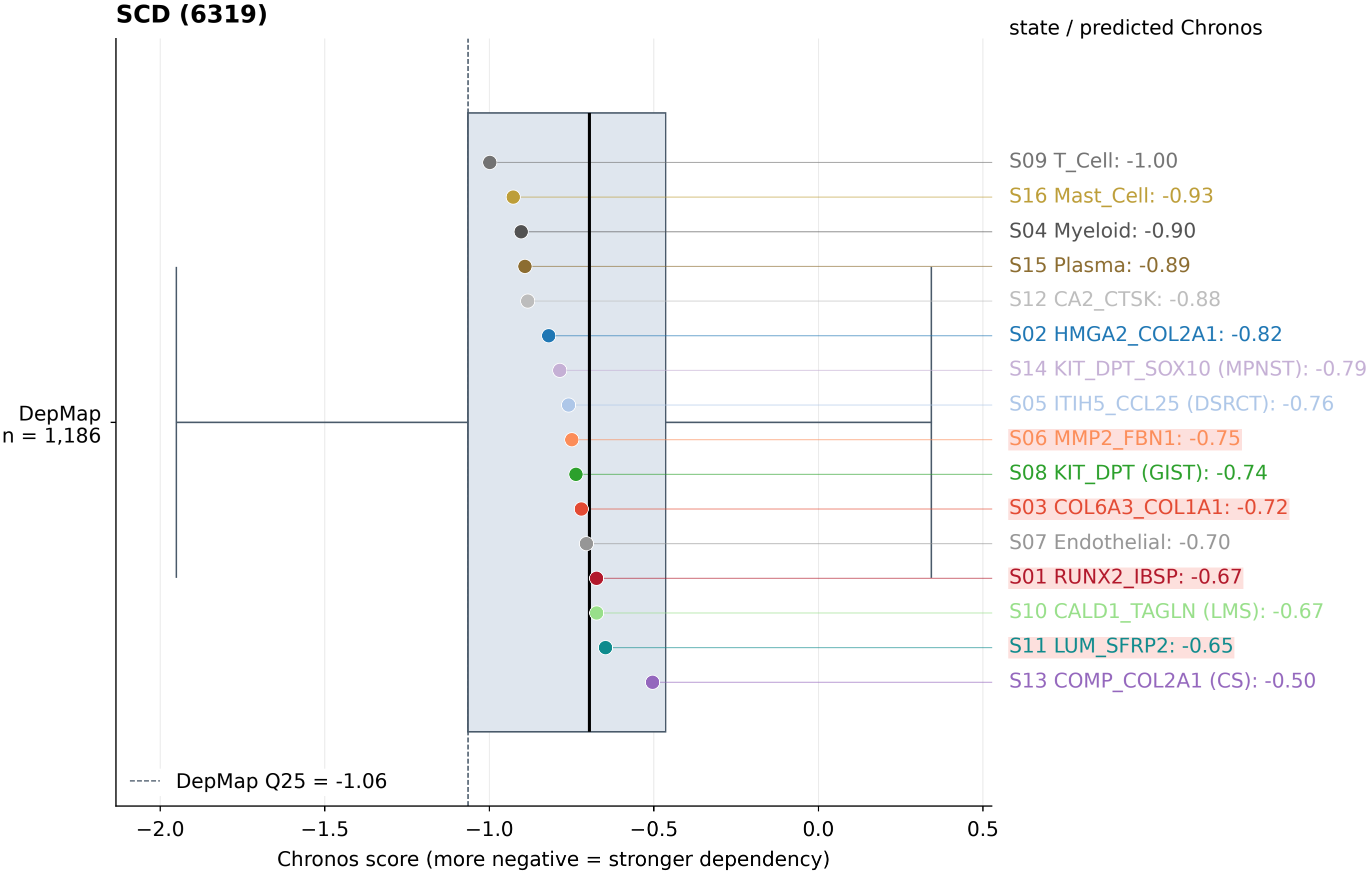

SCD (6319)
state / predicted Chronos
S09 T_Cell: -1.00
S16 Mast_Cell: -0.93
S04 Myeloid: -0.90
S15 Plasma: -0.89
S12 CA2_CTSK: -0.88
S02 HMGA2_COL2A1: -0.82
S14 KIT_DPT_SOX10 (MPNST): -0.79
S05 ITIH5_CCL25 (DSRCT): -0.76
S06 MMP2_FBN1: -0.75
S08 KIT_DPT (GIST): -0.74
S03 COL6A3_COL1A1: -0.72
S07 Endothelial: -0.70
S01 RUNX2_IBSP: -0.67
S10 CALD1_TAGLN (LMS): -0.67
S11 LUM_SFRP2: -0.65
S13 COMP_COL2A1 (CS): -0.50
DepMap
n = 1,186
DepMap Q25 = -1.06
−2.0
−1.5
−1.0
−0.5
0.0
0.5
Chronos score (more negative = stronger dependency)

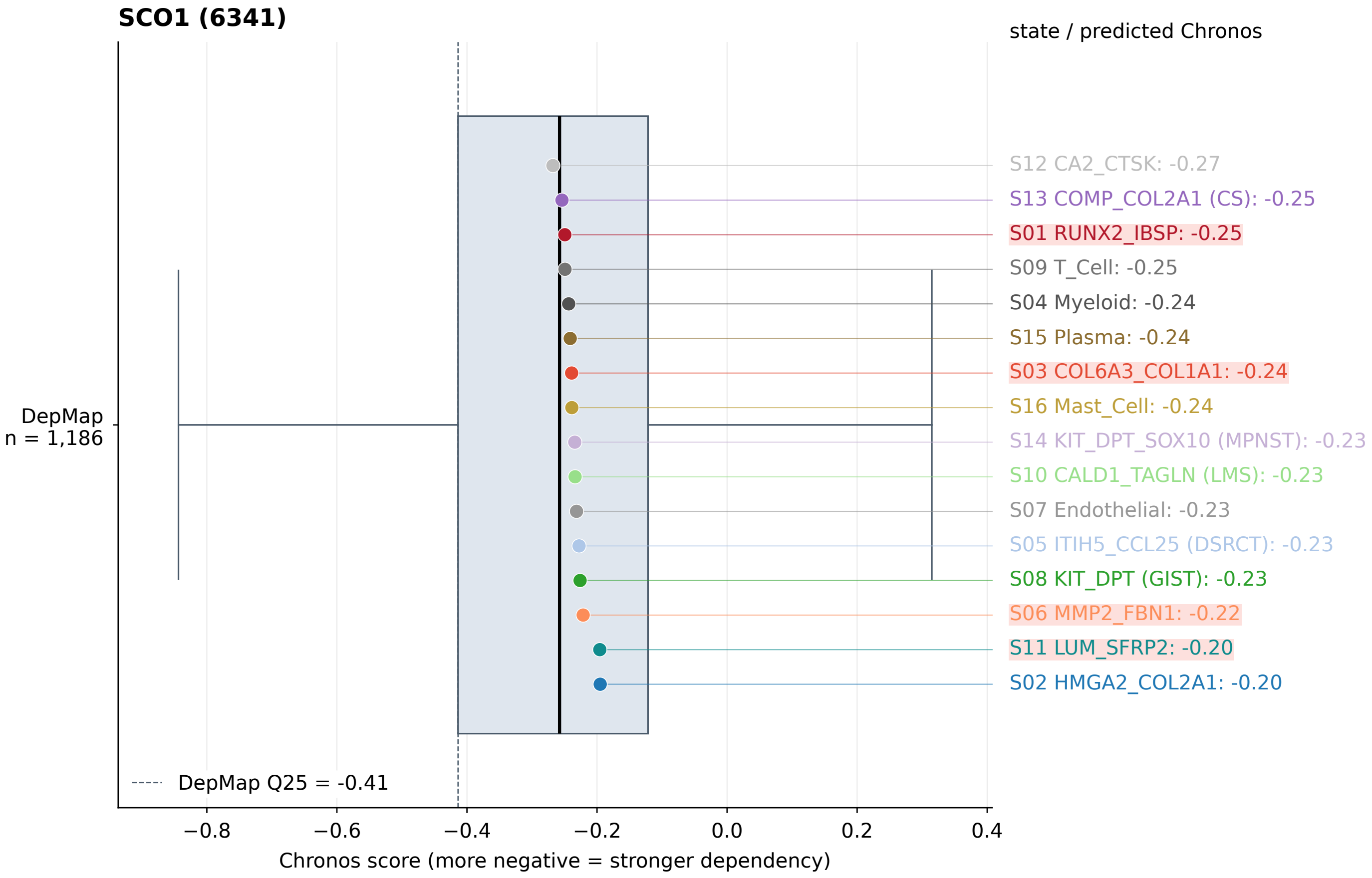

SCO1 (6341)
state / predicted Chronos
S12 CA2_CTSK: -0.27
S13 COMP_COL2A1 (CS): -0.25
S01 RUNX2_IBSP: -0.25
S09 T_Cell: -0.25
S04 Myeloid: -0.24
S15 Plasma: -0.24
S03 COL6A3_COL1A1: -0.24
S16 Mast_Cell: -0.24
S14 KIT_DPT_SOX10 (MPNST): -0.23
S10 CALD1_TAGLN (LMS): -0.23
S07 Endothelial: -0.23
S05 ITIH5_CCL25 (DSRCT): -0.23
S08 KIT_DPT (GIST): -0.23
S06 MMP2_FBN1: -0.22
S11 LUM_SFRP2: -0.20
S02 HMGA2_COL2A1: -0.20
DepMap
n = 1,186
DepMap Q25 = -0.41
−0.8
−0.6
−0.4
−0.2
0.0
0.2
0.4
Chronos score (more negative = stronger dependency)

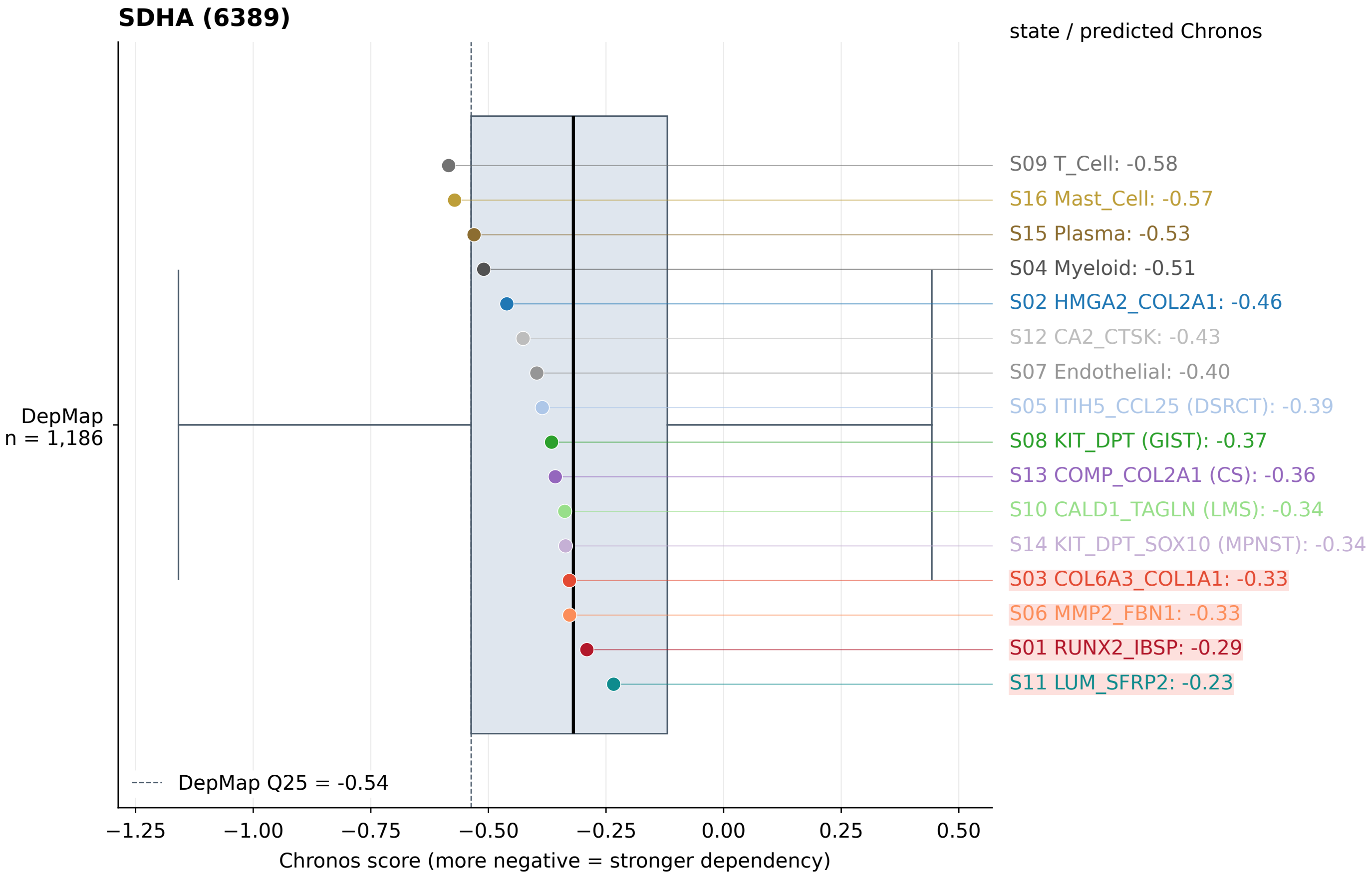

SDHA (6389)
state / predicted Chronos
S09 T_Cell: -0.58
S16 Mast_Cell: -0.57
S15 Plasma: -0.53
S04 Myeloid: -0.51
S02 HMGA2_COL2A1: -0.46
S12 CA2_CTSK: -0.43
S07 Endothelial: -0.40
S05 ITIH5_CCL25 (DSRCT): -0.39
S08 KIT_DPT (GIST): -0.37
S13 COMP_COL2A1 (CS): -0.36
S10 CALD1_TAGLN (LMS): -0.34
S14 KIT_DPT_SOX10 (MPNST): -0.34
S03 COL6A3_COL1A1: -0.33
S06 MMP2_FBN1: -0.33
S01 RUNX2_IBSP: -0.29
S11 LUM_SFRP2: -0.23
DepMap
n = 1,186
DepMap Q25 = -0.54
−1.25
−1.00
−0.75
−0.50
−0.25
0.00
0.25
0.50
Chronos score (more negative = stronger dependency)

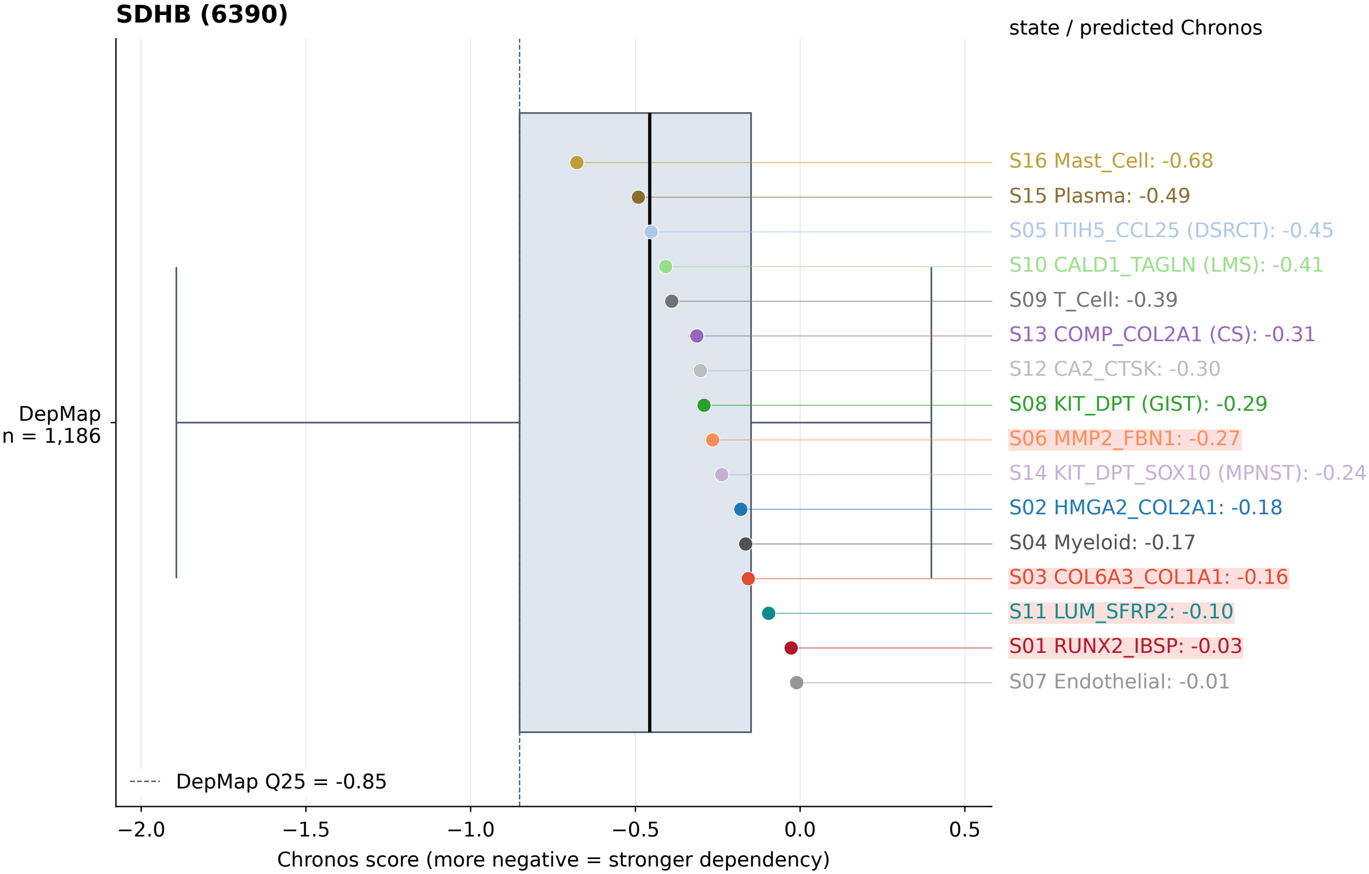

SDHB (6390)
state / predicted Chronos
S16 Mast_Cell: -0.68
S15 Plasma: -0.49
S05 ITIH5_CCL25 (DSRCT): -0.45
S10 CALD1_TAGLN (LMS): -0.41
S09 T_Cell: -0.39
S13 COMP_COL2A1 (CS): -0.31
S12 CA2_CTSK: -0.30
S08 KIT_DPT (GIST): -0.29
S06 MMP2_FBN1: -0.27
S14 KIT_DPT_SOX10 (MPNST): -0.24
S02 HMGA2_COL2A1: -0.18
S04 Myeloid: -0.17
S03 COL6A3_COL1A1: -0.16
S11 LUM_SFRP2: -0.10
S01 RUNX2_IBSP: -0.03
S07 Endothelial: -0.01
DepMap
n = 1,186
DepMap Q25 = -0.85
−2.0 −1.5 −1.0 −0.5 0.0 0.5
Chronos score (more negative = stronger dependency)

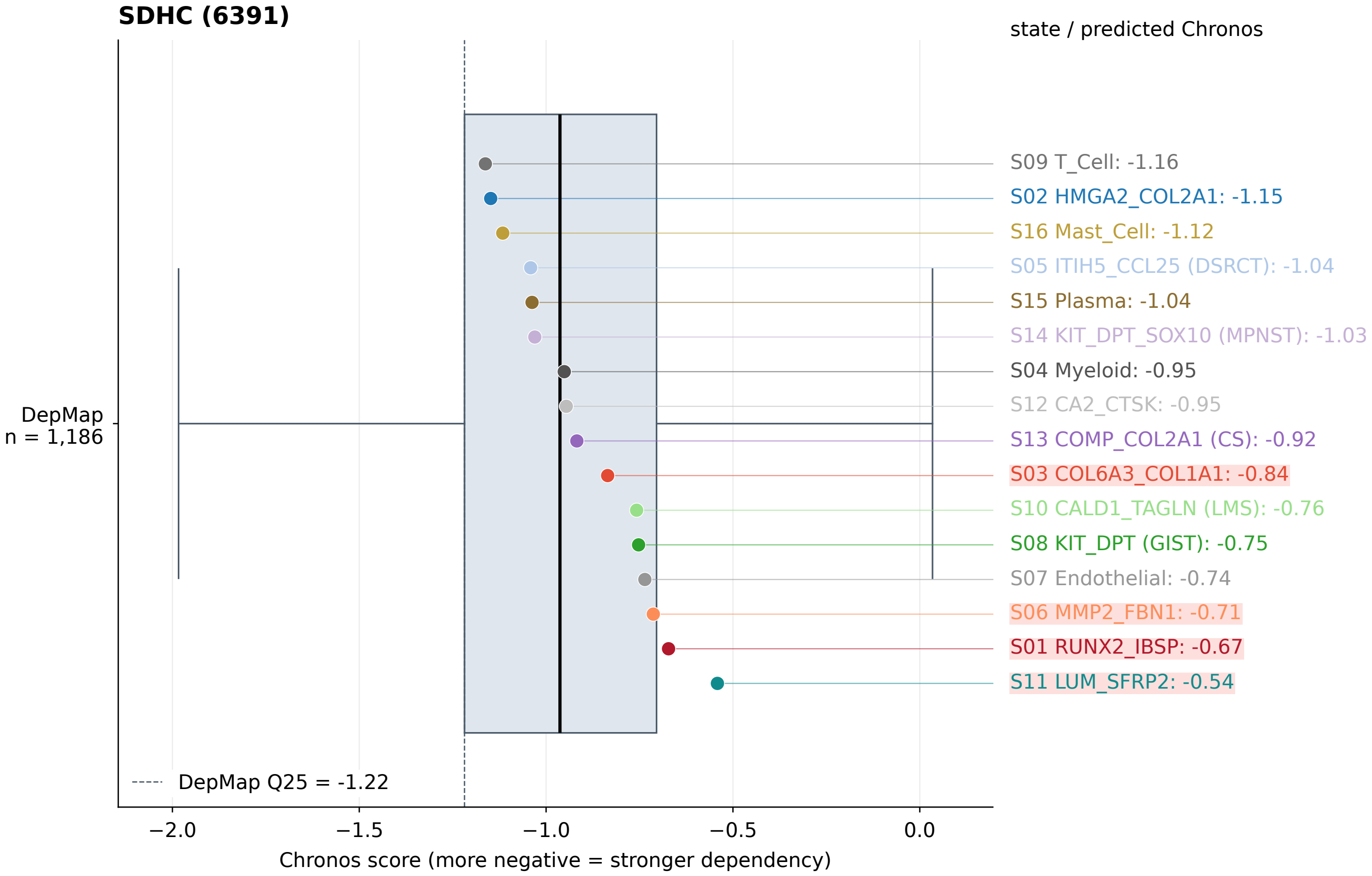

SDHC (6391)
state / predicted Chronos
S09 T_Cell: -1.16
S02 HMGA2_COL2A1: -1.15
S16 Mast_Cell: -1.12
S05 ITIH5_CCL25 (DSRCT): -1.04
S15 Plasma: -1.04
S14 KIT_DPT_SOX10 (MPNST): -1.03
S04 Myeloid: -0.95
S12 CA2_CTSK: -0.95
S13 COMP_COL2A1 (CS): -0.92
S03 COL6A3_COL1A1: -0.84
S10 CALD1_TAGLN (LMS): -0.76
S08 KIT_DPT (GIST): -0.75
S07 Endothelial: -0.74
S06 MMP2_FBN1: -0.71
S01 RUNX2_IBSP: -0.67
S11 LUM_SFRP2: -0.54
DepMap
n = 1,186
DepMap Q25 = -1.22
−2.0
−1.5
−1.0
−0.5
0.0
Chronos score (more negative = stronger dependency)

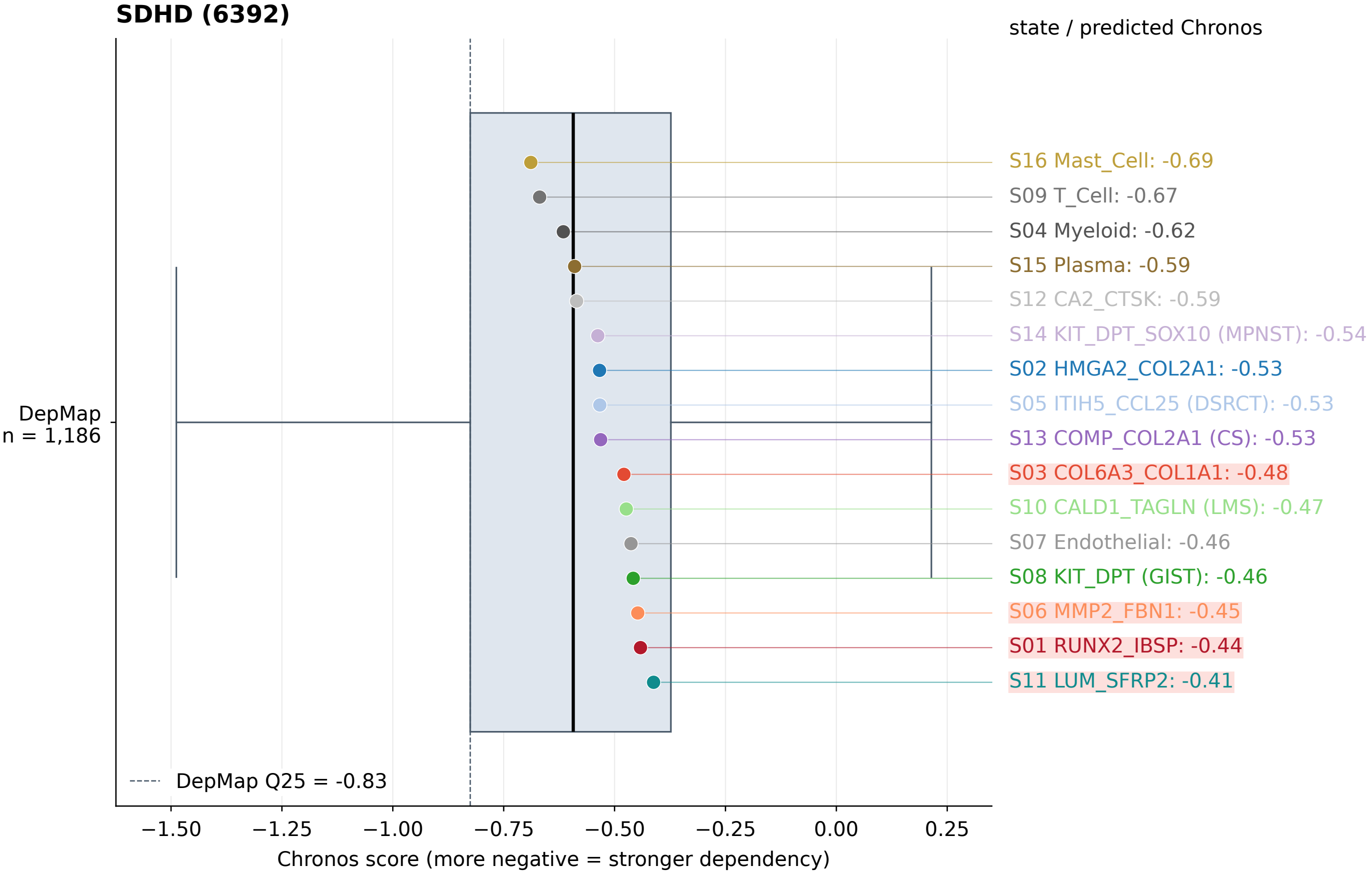

SDHD (6392)
state / predicted Chronos
S16 Mast_Cell: -0.69
S09 T_Cell: -0.67
S04 Myeloid: -0.62
S15 Plasma: -0.59
S12 CA2_CTSK: -0.59
S14 KIT_DPT_SOX10 (MPNST): -0.54
S02 HMGA2_COL2A1: -0.53
S05 ITIH5_CCL25 (DSRCT): -0.53
S13 COMP_COL2A1 (CS): -0.53
S03 COL6A3_COL1A1: -0.48
S10 CALD1_TAGLN (LMS): -0.47
S07 Endothelial: -0.46
S08 KIT_DPT (GIST): -0.46
S06 MMP2_FBN1: -0.45
S01 RUNX2_IBSP: -0.44
S11 LUM_SFRP2: -0.41
DepMap
n = 1,186
DepMap Q25 = -0.83
−1.50 −1.25 −1.00 −0.75 −0.50 −0.25 0.00 0.25
Chronos score (more negative = stronger dependency)

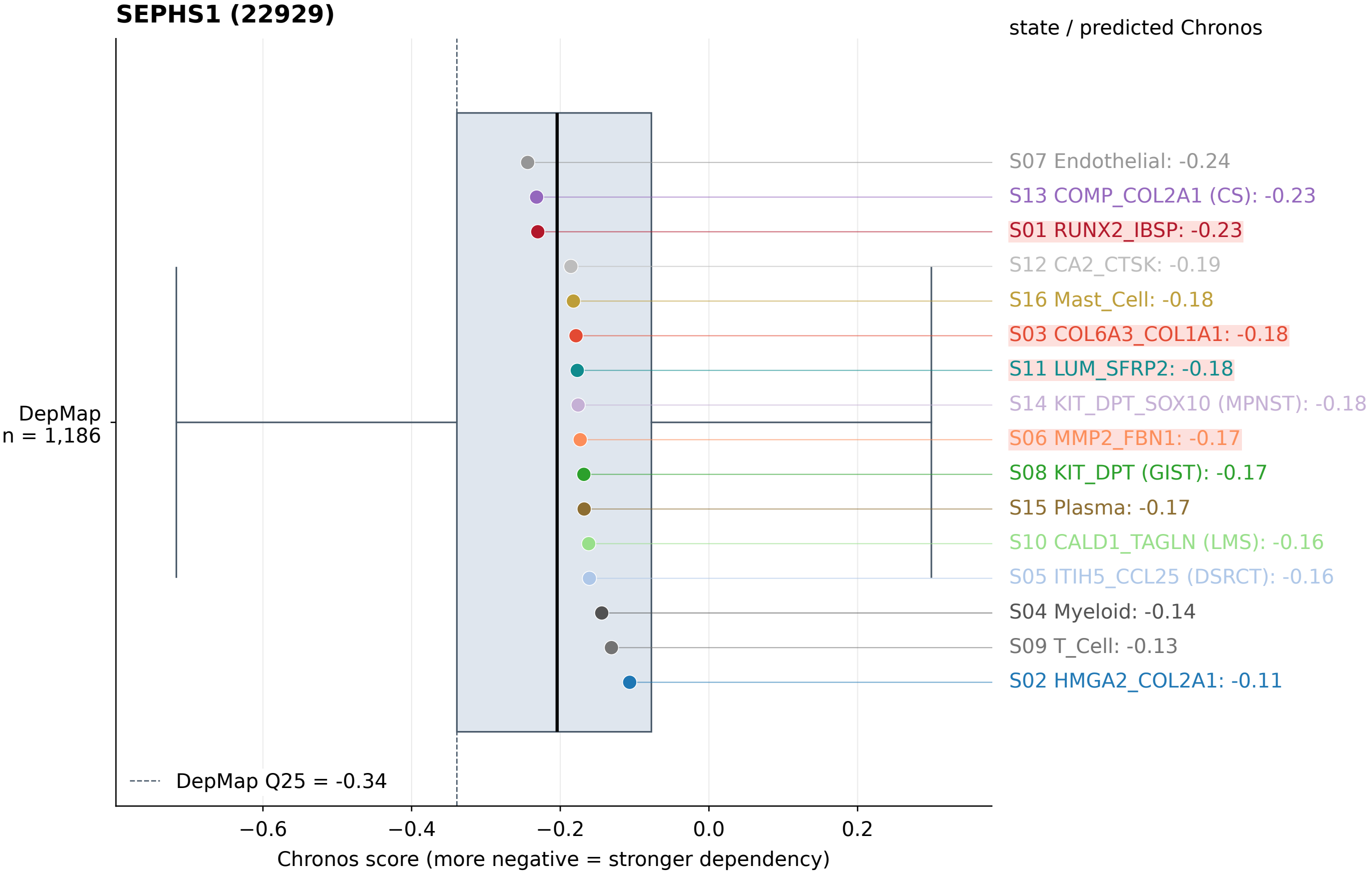

SEPHS1 (22929)
state / predicted Chronos
S07 Endothelial: -0.24
S13 COMP_COL2A1 (CS): -0.23
S01 RUNX2_IBSP: -0.23
S12 CA2_CTSK: -0.19
S16 Mast_Cell: -0.18
S03 COL6A3_COL1A1: -0.18
S11 LUM_SFRP2: -0.18
S14 KIT_DPT_SOX10 (MPNST): -0.18
S06 MMP2_FBN1: -0.17
S08 KIT_DPT (GIST): -0.17
S15 Plasma: -0.17
S10 CALD1_TAGLN (LMS): -0.16
S05 ITIH5_CCL25 (DSRCT): -0.16
S04 Myeloid: -0.14
S09 T_Cell: -0.13
S02 HMGA2_COL2A1: -0.11
DepMap
n = 1,186
DepMap Q25 = -0.34
−0.6
−0.4
−0.2
0.0
0.2
Chronos score (more negative = stronger dependency)

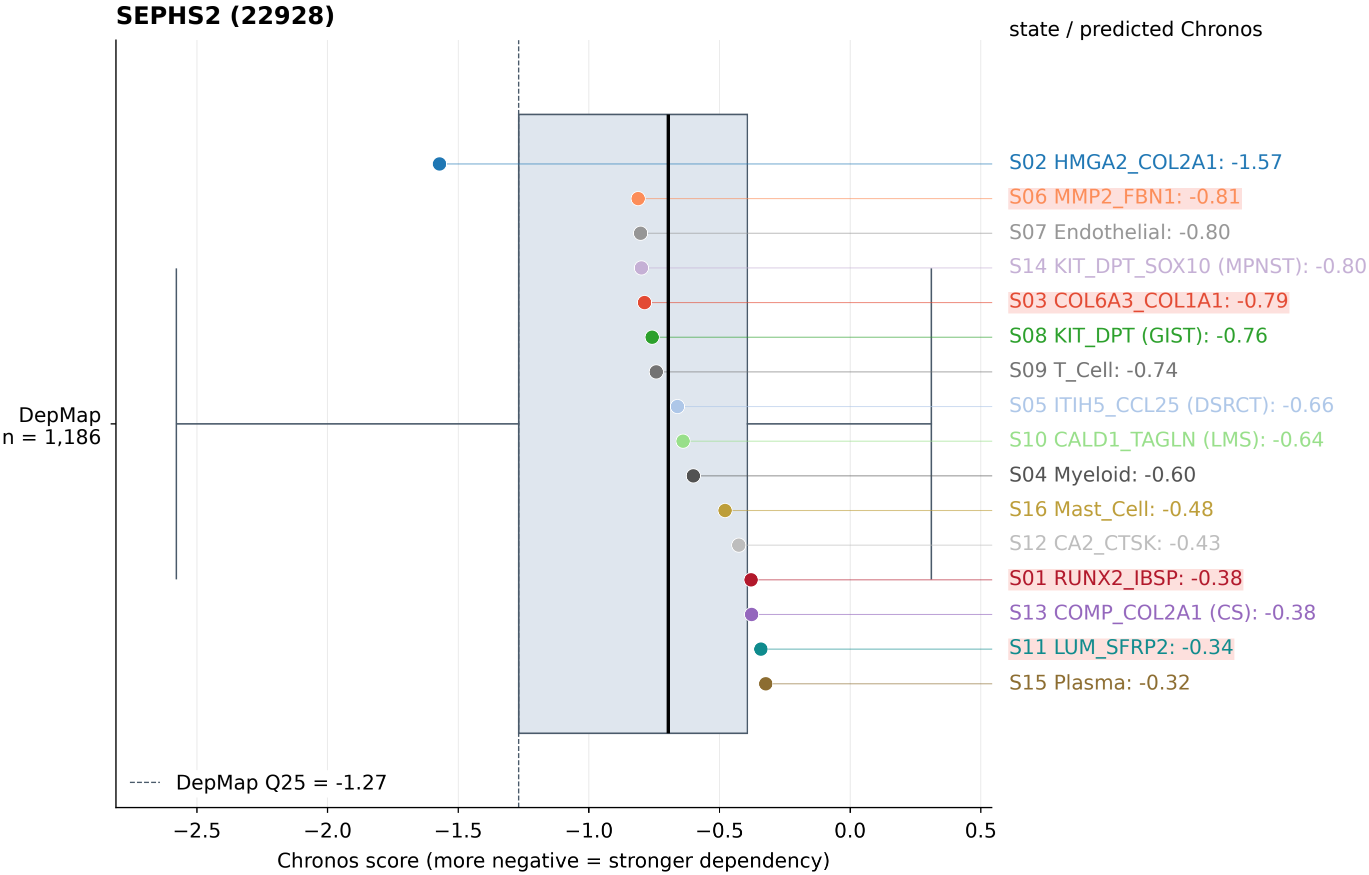

SEPHS2 (22928)
state / predicted Chronos
S02 HMGA2_COL2A1: -1.57
S06 MMP2_FBN1: -0.81
S07 Endothelial: -0.80
S14 KIT_DPT_SOX10 (MPNST): -0.80
S03 COL6A3_COL1A1: -0.79
S08 KIT_DPT (GIST): -0.76
S09 T_Cell: -0.74
S05 ITIH5_CCL25 (DSRCT): -0.66
S10 CALD1_TAGLN (LMS): -0.64
S04 Myeloid: -0.60
S16 Mast_Cell: -0.48
S12 CA2_CTSK: -0.43
S01 RUNX2_IBSP: -0.38
S13 COMP_COL2A1 (CS): -0.38
S11 LUM_SFRP2: -0.34
S15 Plasma: -0.32
DepMap
n = 1,186
DepMap Q25 = -1.27
−2.5 −2.0 −1.5 −1.0 −0.5 0.0 0.5
Chronos score (more negative = stronger dependency)

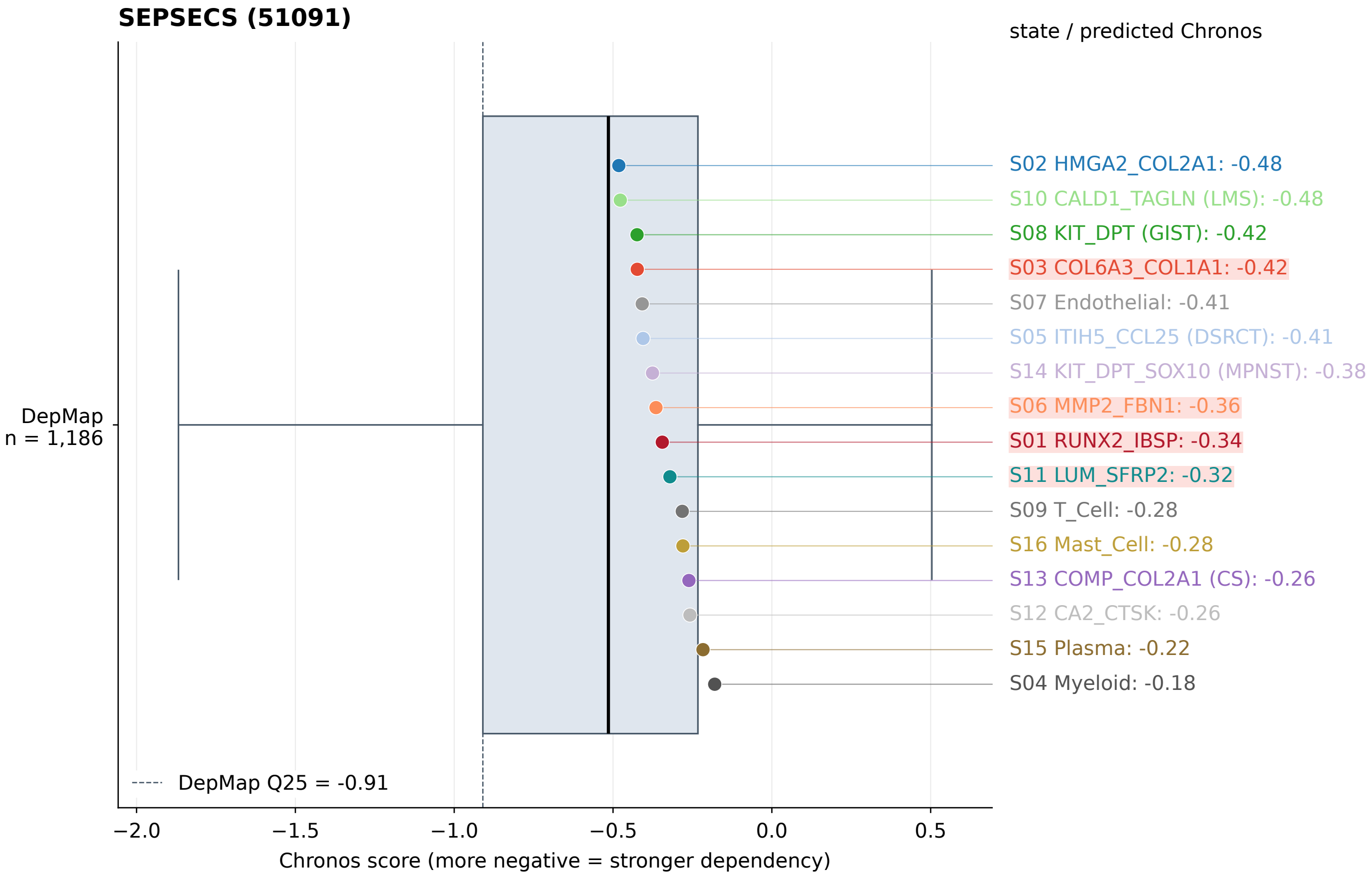

SEPSECS (51091)
state / predicted Chronos
DepMap
n = 1,186
S02 HMGA2_COL2A1: -0.48
S10 CALD1_TAGLN (LMS): -0.48
S08 KIT_DPT (GIST): -0.42
S03 COL6A3_COL1A1: -0.42
S07 Endothelial: -0.41
S05 ITIH5_CCL25 (DSRCT): -0.41
S14 KIT_DPT_SOX10 (MPNST): -0.38
S06 MMP2_FBN1: -0.36
S01 RUNX2_IBSP: -0.34
S11 LUM_SFRP2: -0.32
S09 T_Cell: -0.28
S16 Mast_Cell: -0.28
S13 COMP_COL2A1 (CS): -0.26
S12 CA2_CTSK: -0.26
S15 Plasma: -0.22
S04 Myeloid: -0.18
DepMap Q25 = -0.91
−2.0
−1.5
−1.0
−0.5
0.0
0.5
Chronos score (more negative = stronger dependency)

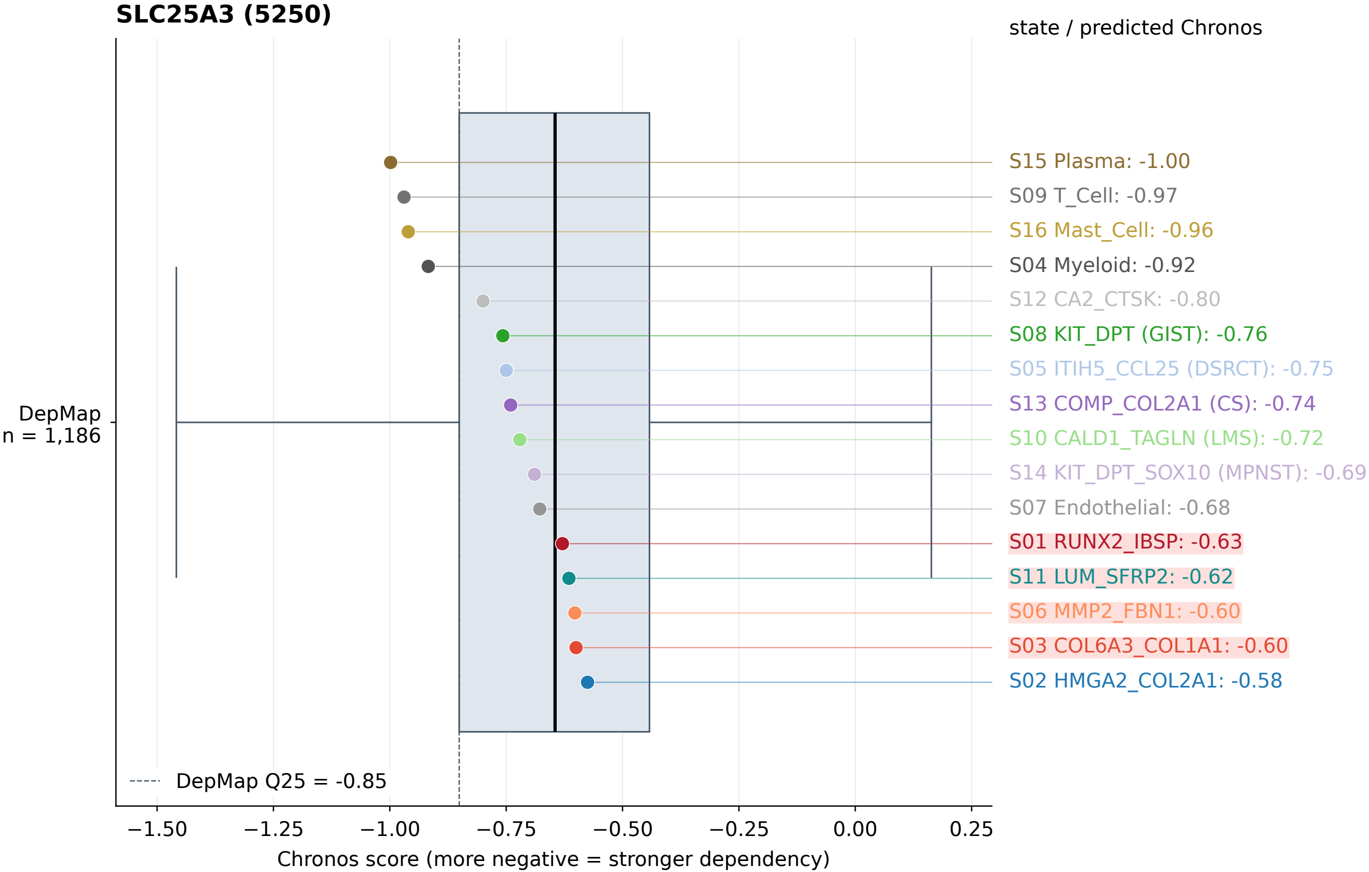

SLC25A3 (5250)
state / predicted Chronos
S15 Plasma: -1.00
S09 T_Cell: -0.97
S16 Mast_Cell: -0.96
S04 Myeloid: -0.92
S12 CA2_CTSK: -0.80
S08 KIT_DPT (GIST): -0.76
S05 ITIH5_CCL25 (DSRCT): -0.75
S13 COMP_COL2A1 (CS): -0.74
S10 CALD1_TAGLN (LMS): -0.72
S14 KIT_DPT_SOX10 (MPNST): -0.69
S07 Endothelial: -0.68
S01 RUNX2_IBSP: -0.63
S11 LUM_SFRP2: -0.62
S06 MMP2_FBN1: -0.60
S03 COL6A3_COL1A1: -0.60
S02 HMGA2_COL2A1: -0.58
DepMap
n = 1,186
DepMap Q25 = -0.85
−1.50 −1.25 −1.00 −0.75 −0.50 −0.25 0.00 0.25
Chronos score (more negative = stronger dependency)

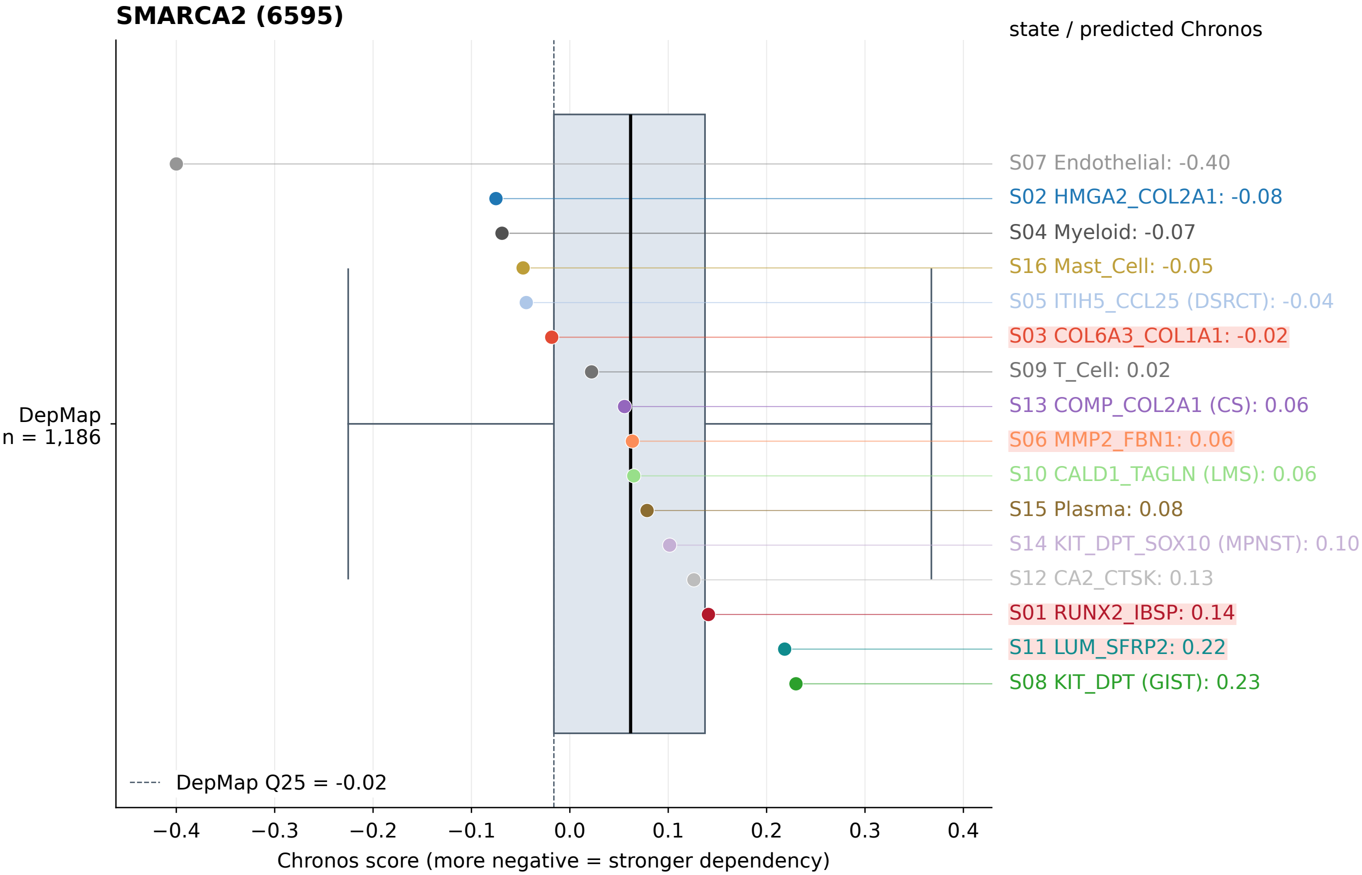

SMARCA2 (6595)
state / predicted Chronos
S07 Endothelial: -0.40
S02 HMGA2_COL2A1: -0.08
S04 Myeloid: -0.07
S16 Mast_Cell: -0.05
S05 ITIH5_CCL25 (DSRCT): -0.04
S03 COL6A3_COL1A1: -0.02
S09 T_Cell: 0.02
S13 COMP_COL2A1 (CS): 0.06
S06 MMP2_FBN1: 0.06
S10 CALD1_TAGLN (LMS): 0.06
S15 Plasma: 0.08
S14 KIT_DPT_SOX10 (MPNST): 0.10
S12 CA2_CTSK: 0.13
S01 RUNX2_IBSP: 0.14
S11 LUM_SFRP2: 0.22
S08 KIT_DPT (GIST): 0.23
DepMap
n = 1,186
DepMap Q25 = -0.02
−0.4 −0.3 −0.2 −0.1 0.0 0.1 0.2 0.3 0.4
Chronos score (more negative = stronger dependency)

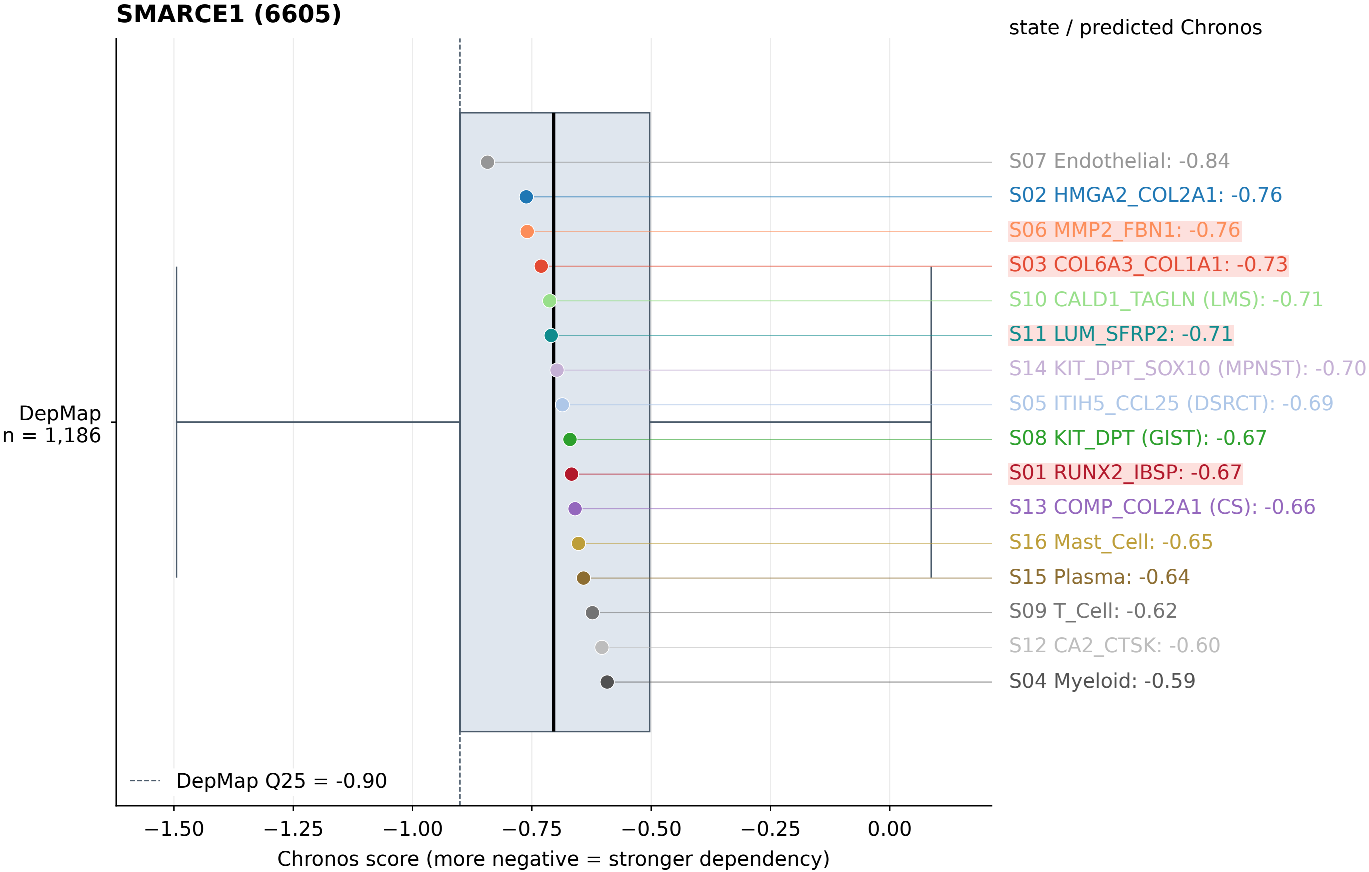

SMARCE1 (6605)
state / predicted Chronos
S07 Endothelial: -0.84
S02 HMGA2_COL2A1: -0.76
S06 MMP2_FBN1: -0.76
S03 COL6A3_COL1A1: -0.73
S10 CALD1_TAGLN (LMS): -0.71
S11 LUM_SFRP2: -0.71
S14 KIT_DPT_SOX10 (MPNST): -0.70
S05 ITIH5_CCL25 (DSRCT): -0.69
S08 KIT_DPT (GIST): -0.67
S01 RUNX2_IBSP: -0.67
S13 COMP_COL2A1 (CS): -0.66
S16 Mast_Cell: -0.65
S15 Plasma: -0.64
S09 T_Cell: -0.62
S12 CA2_CTSK: -0.60
S04 Myeloid: -0.59
DepMap
n = 1,186
DepMap Q25 = -0.90
−1.50
−1.25
−1.00
−0.75
−0.50
−0.25
0.00
Chronos score (more negative = stronger dependency)

### SNAI2 (6591)

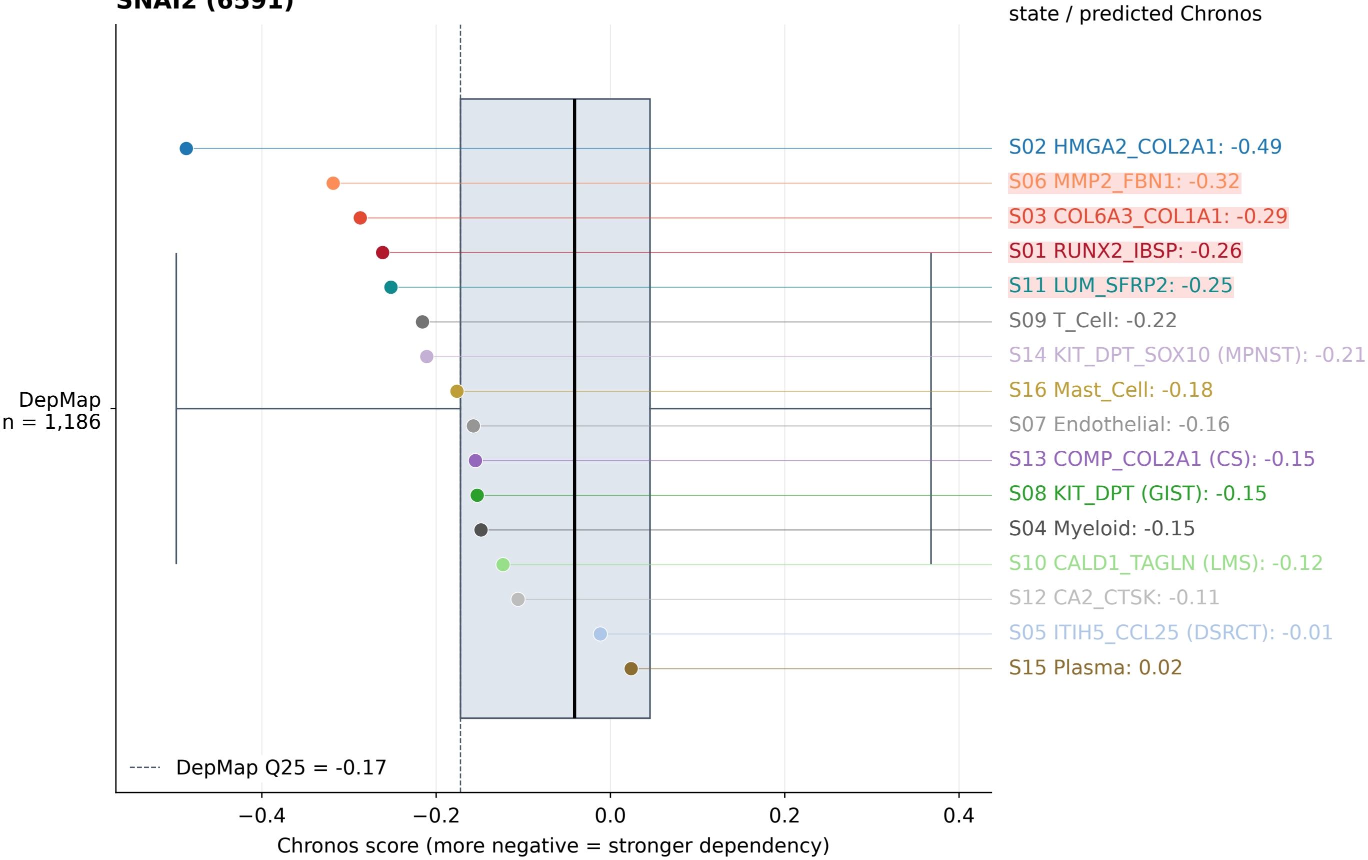

state / predicted Chronos
S02 HMGA2_COL2A1: -0.49
S06 MMP2_FBN1: -0.32
S03 COL6A3_COL1A1: -0.29
S01 RUNX2_IBSP: -0.26
S11 LUM_SFRP2: -0.25
S09 T_Cell: -0.22
S14 KIT_DPT_SOX10 (MPNST): -0.21
S16 Mast_Cell: -0.18
S07 Endothelial: -0.16
S13 COMP_COL2A1 (CS): -0.15
S08 KIT_DPT (GIST): -0.15
S04 Myeloid: -0.15
S10 CALD1_TAGLN (LMS): -0.12
S12 CA2_CTSK: -0.11
S05 ITIH5_CCL25 (DSRCT): -0.01
S15 Plasma: 0.02
DepMap
n = 1,186
DepMap Q25 = -0.17
−0.4
−0.2
0.0
0.2
0.4
Chronos score (more negative = stronger dependency)

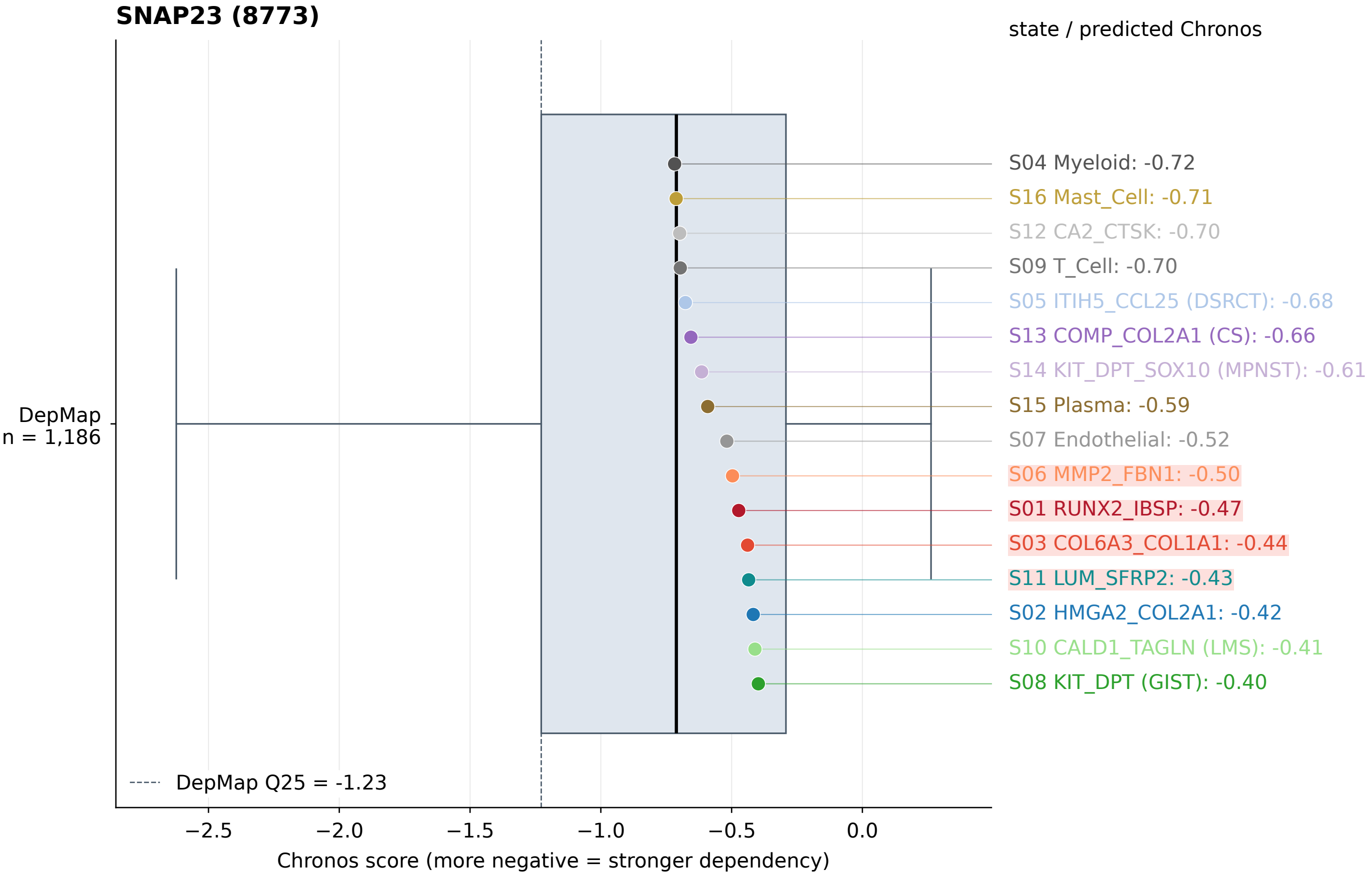

SNAP23 (8773)
state / predicted Chronos
S04 Myeloid: -0.72
S16 Mast_Cell: -0.71
S12 CA2_CTSK: -0.70
S09 T_Cell: -0.70
S05 ITIH5_CCL25 (DSRCT): -0.68
S13 COMP_COL2A1 (CS): -0.66
S14 KIT_DPT_SOX10 (MPNST): -0.61
S15 Plasma: -0.59
S07 Endothelial: -0.52
S06 MMP2_FBN1: -0.50
S01 RUNX2_IBSP: -0.47
S03 COL6A3_COL1A1: -0.44
S11 LUM_SFRP2: -0.43
S02 HMGA2_COL2A1: -0.42
S10 CALD1_TAGLN (LMS): -0.41
S08 KIT_DPT (GIST): -0.40
DepMap
n = 1,186
DepMap Q25 = -1.23
−2.5
−2.0
−1.5
−1.0
−0.5
0.0
Chronos score (more negative = stronger dependency)

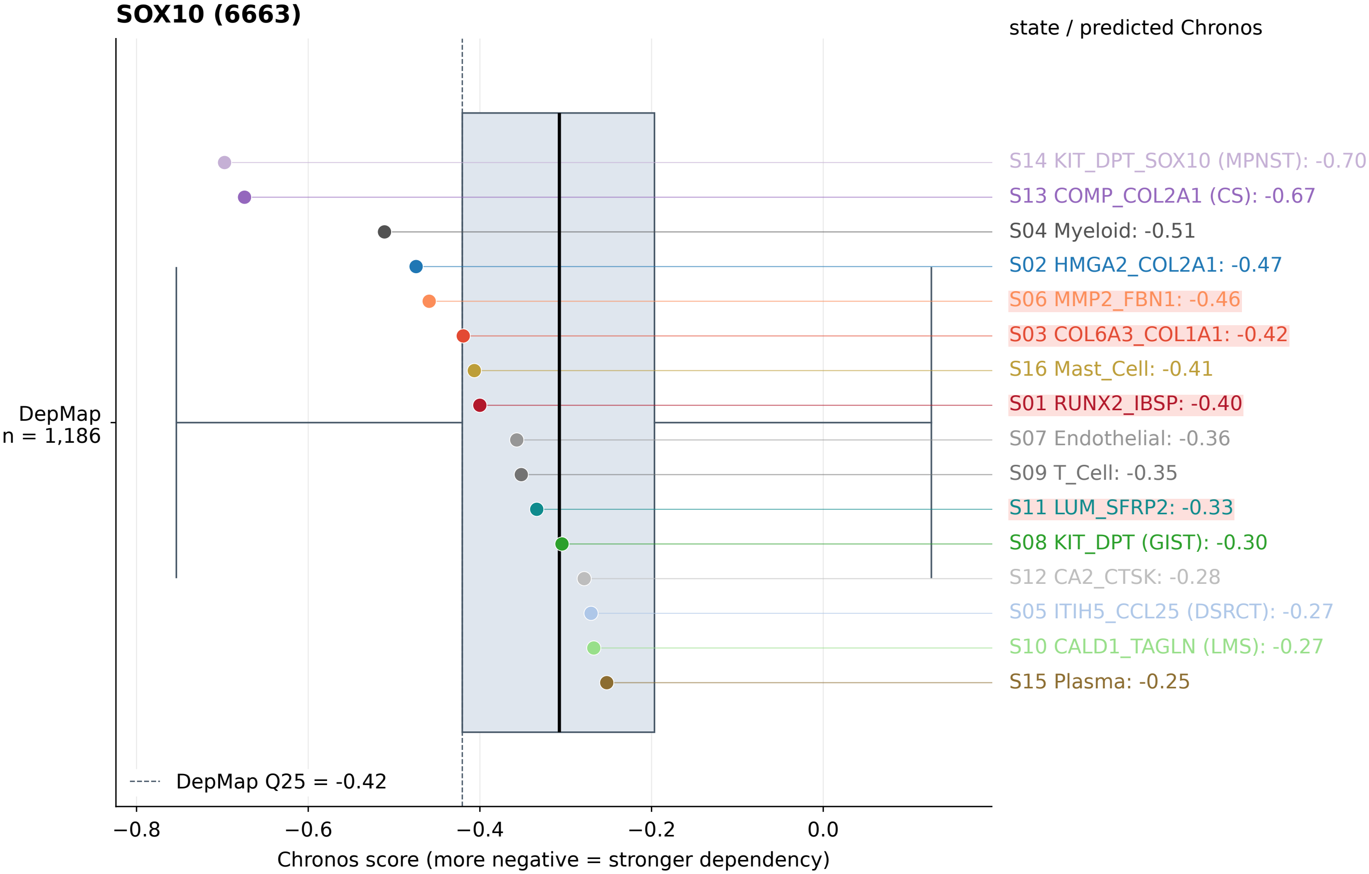

SOX10 (6663)
state / predicted Chronos
S14 KIT_DPT_SOX10 (MPNST): -0.70
S13 COMP_COL2A1 (CS): -0.67
S04 Myeloid: -0.51
S02 HMGA2_COL2A1: -0.47
S06 MMP2_FBN1: -0.46
S03 COL6A3_COL1A1: -0.42
S16 Mast_Cell: -0.41
S01 RUNX2_IBSP: -0.40
S07 Endothelial: -0.36
S09 T_Cell: -0.35
S11 LUM_SFRP2: -0.33
S08 KIT_DPT (GIST): -0.30
S12 CA2_CTSK: -0.28
S05 ITIH5_CCL25 (DSRCT): -0.27
S10 CALD1_TAGLN (LMS): -0.27
S15 Plasma: -0.25
DepMap
n = 1,186
DepMap Q25 = -0.42
−0.8
−0.6
−0.4
−0.2
0.0
Chronos score (more negative = stronger dependency)

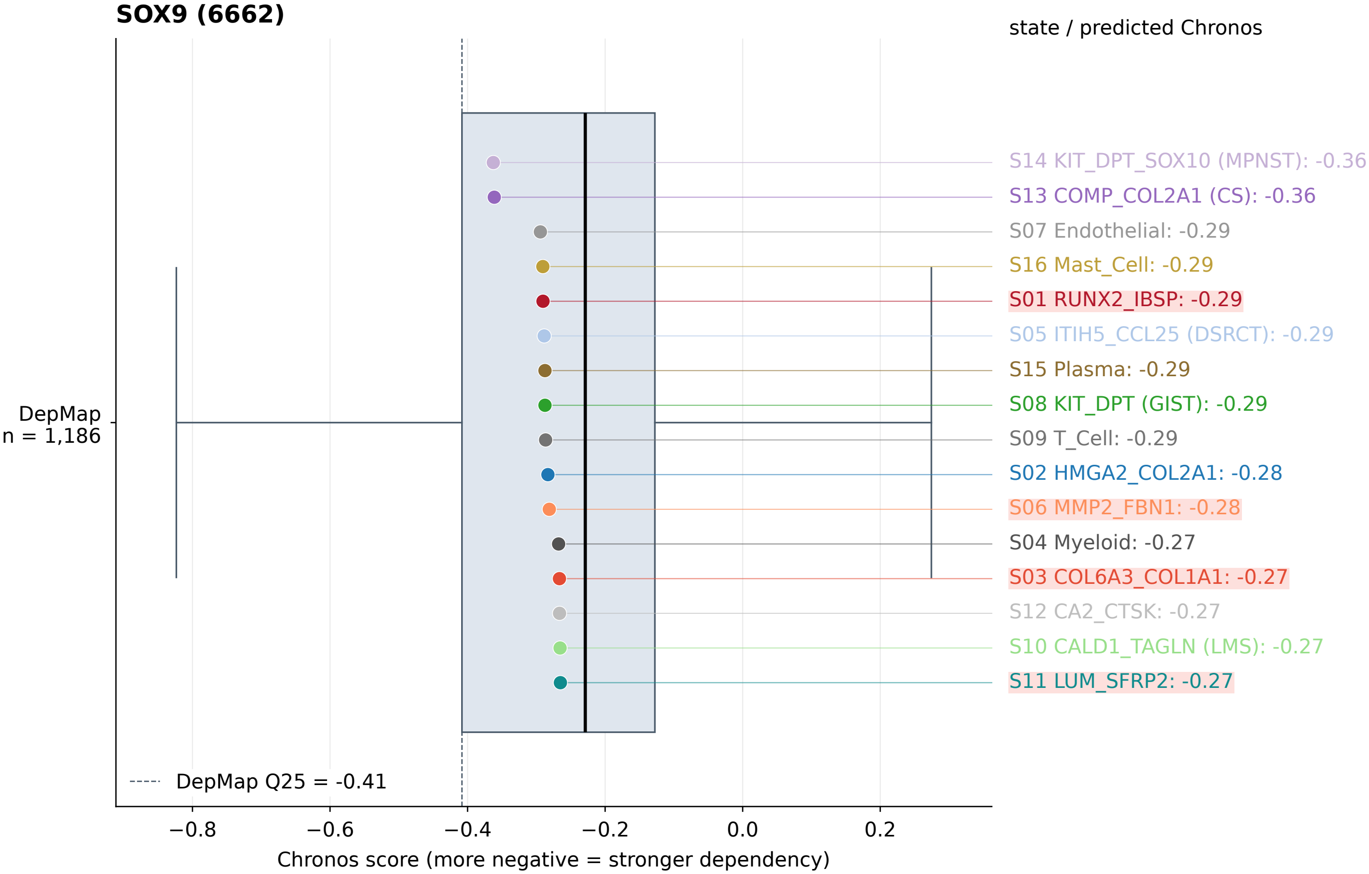

SOX9 (6662)
state / predicted Chronos
S14 KIT_DPT_SOX10 (MPNST): -0.36
S13 COMP_COL2A1 (CS): -0.36
S07 Endothelial: -0.29
S16 Mast_Cell: -0.29
S01 RUNX2_IBSP: -0.29
S05 ITIH5_CCL25 (DSRCT): -0.29
S15 Plasma: -0.29
S08 KIT_DPT (GIST): -0.29
S09 T_Cell: -0.29
S02 HMGA2_COL2A1: -0.28
S06 MMP2_FBN1: -0.28
S04 Myeloid: -0.27
S03 COL6A3_COL1A1: -0.27
S12 CA2_CTSK: -0.27
S10 CALD1_TAGLN (LMS): -0.27
S11 LUM_SFRP2: -0.27
DepMap
n = 1,186
DepMap Q25 = -0.41
−0.8
−0.6
−0.4
−0.2
0.0
0.2
Chronos score (more negative = stronger dependency)

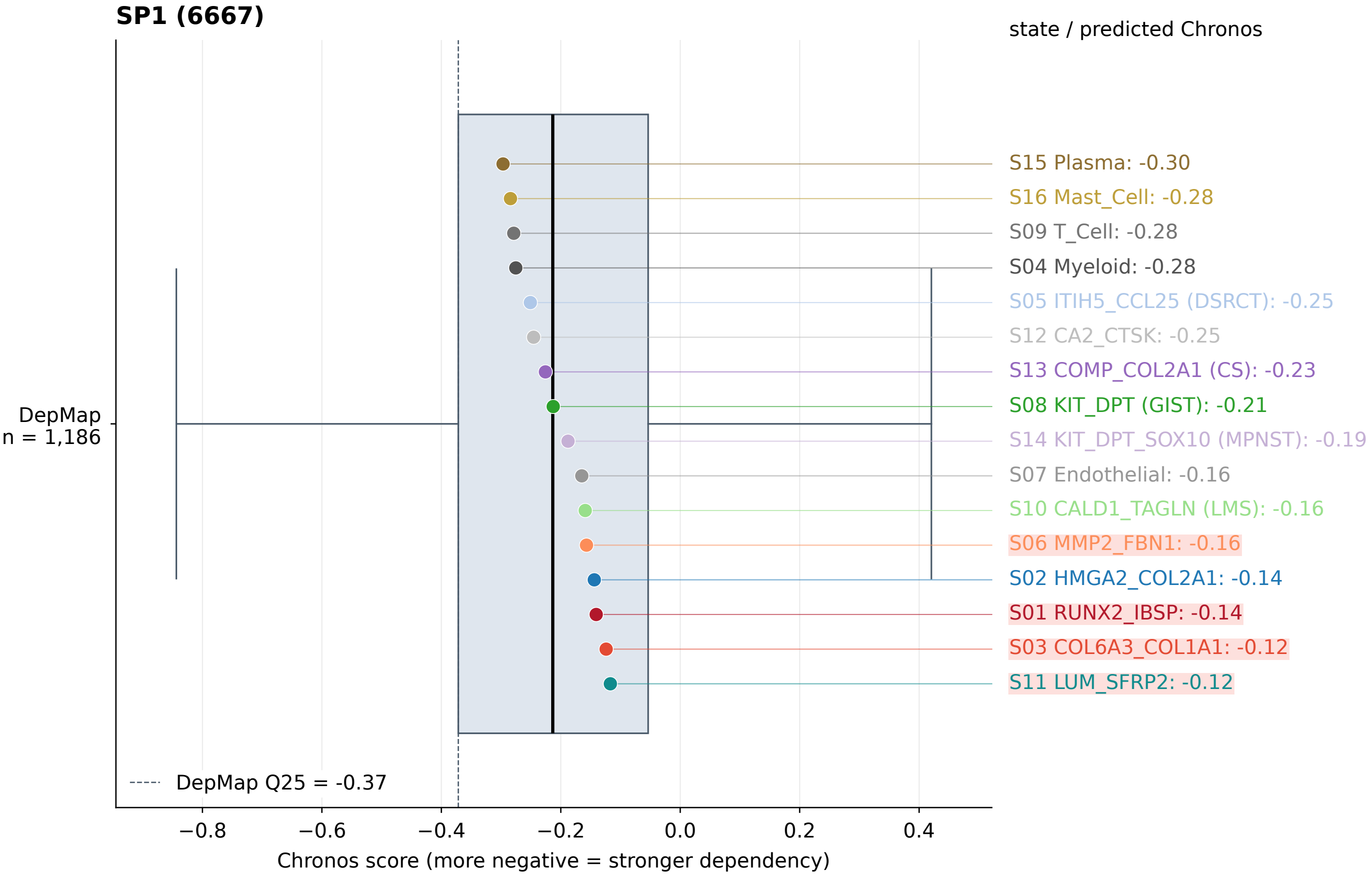

SP1 (6667)
state / predicted Chronos
S15 Plasma: -0.30
S16 Mast_Cell: -0.28
S09 T_Cell: -0.28
S04 Myeloid: -0.28
S05 ITIH5_CCL25 (DSRCT): -0.25
S12 CA2_CTSK: -0.25
S13 COMP_COL2A1 (CS): -0.23
S08 KIT_DPT (GIST): -0.21
S14 KIT_DPT_SOX10 (MPNST): -0.19
S07 Endothelial: -0.16
S10 CALD1_TAGLN (LMS): -0.16
S06 MMP2_FBN1: -0.16
S02 HMGA2_COL2A1: -0.14
S01 RUNX2_IBSP: -0.14
S03 COL6A3_COL1A1: -0.12
S11 LUM_SFRP2: -0.12
DepMap
n = 1,186
DepMap Q25 = -0.37
−0.8 −0.6 −0.4 −0.2 0.0 0.2 0.4
Chronos score (more negative = stronger dependency)

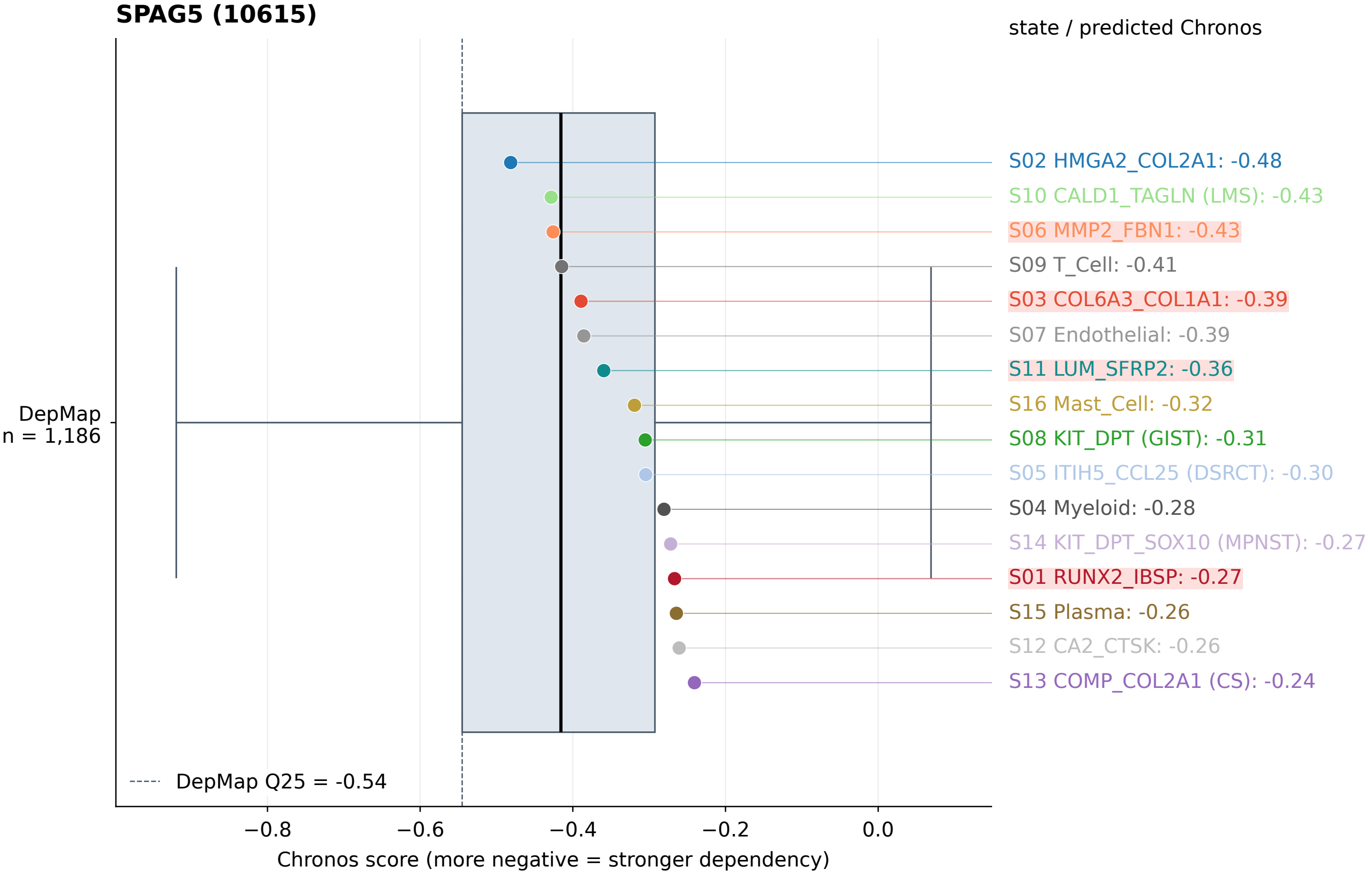

SPAG5 (10615)
state / predicted Chronos
S02 HMGA2_COL2A1: -0.48
S10 CALD1_TAGLN (LMS): -0.43
S06 MMP2_FBN1: -0.43
S09 T_Cell: -0.41
S03 COL6A3_COL1A1: -0.39
S07 Endothelial: -0.39
S11 LUM_SFRP2: -0.36
S16 Mast_Cell: -0.32
S08 KIT_DPT (GIST): -0.31
S05 ITIH5_CCL25 (DSRCT): -0.30
S04 Myeloid: -0.28
S14 KIT_DPT_SOX10 (MPNST): -0.27
S01 RUNX2_IBSP: -0.27
S15 Plasma: -0.26
S12 CA2_CTSK: -0.26
S13 COMP_COL2A1 (CS): -0.24
DepMap
n = 1,186
DepMap Q25 = -0.54
−0.8
−0.6
−0.4
−0.2
0.0
Chronos score (more negative = stronger dependency)

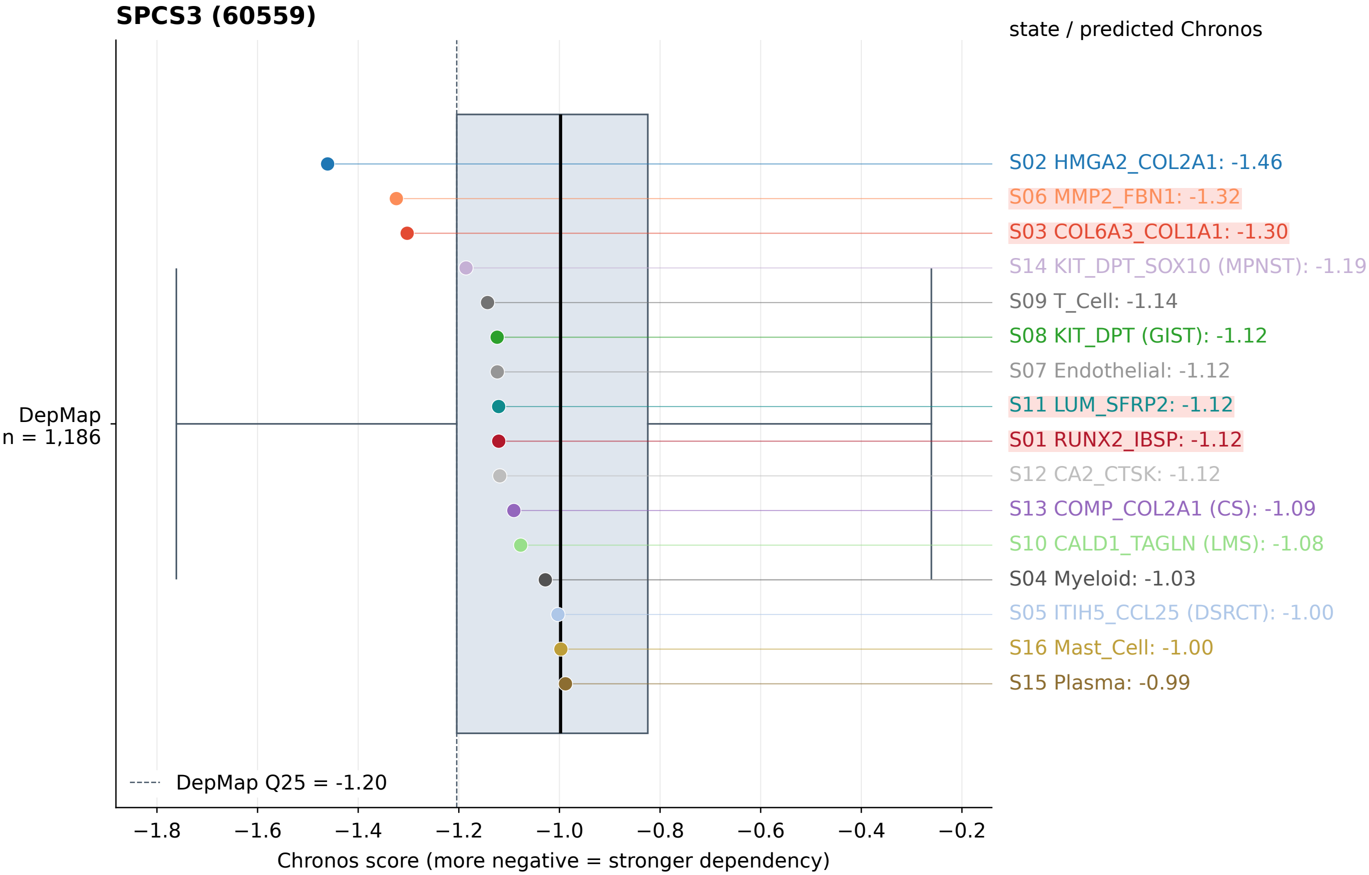

SPCS3 (60559)
state / predicted Chronos
S02 HMGA2_COL2A1: -1.46
S06 MMP2_FBN1: -1.32
S03 COL6A3_COL1A1: -1.30
S14 KIT_DPT_SOX10 (MPNST): -1.19
S09 T_Cell: -1.14
S08 KIT_DPT (GIST): -1.12
S07 Endothelial: -1.12
S11 LUM_SFRP2: -1.12
S01 RUNX2_IBSP: -1.12
S12 CA2_CTSK: -1.12
S13 COMP_COL2A1 (CS): -1.09
S10 CALD1_TAGLN (LMS): -1.08
S04 Myeloid: -1.03
S05 ITIH5_CCL25 (DSRCT): -1.00
S16 Mast_Cell: -1.00
S15 Plasma: -0.99
DepMap
n = 1,186
DepMap Q25 = -1.20
−1.8
−1.6
−1.4
−1.2
−1.0
−0.8
−0.6
−0.4
−0.2
Chronos score (more negative = stronger dependency)

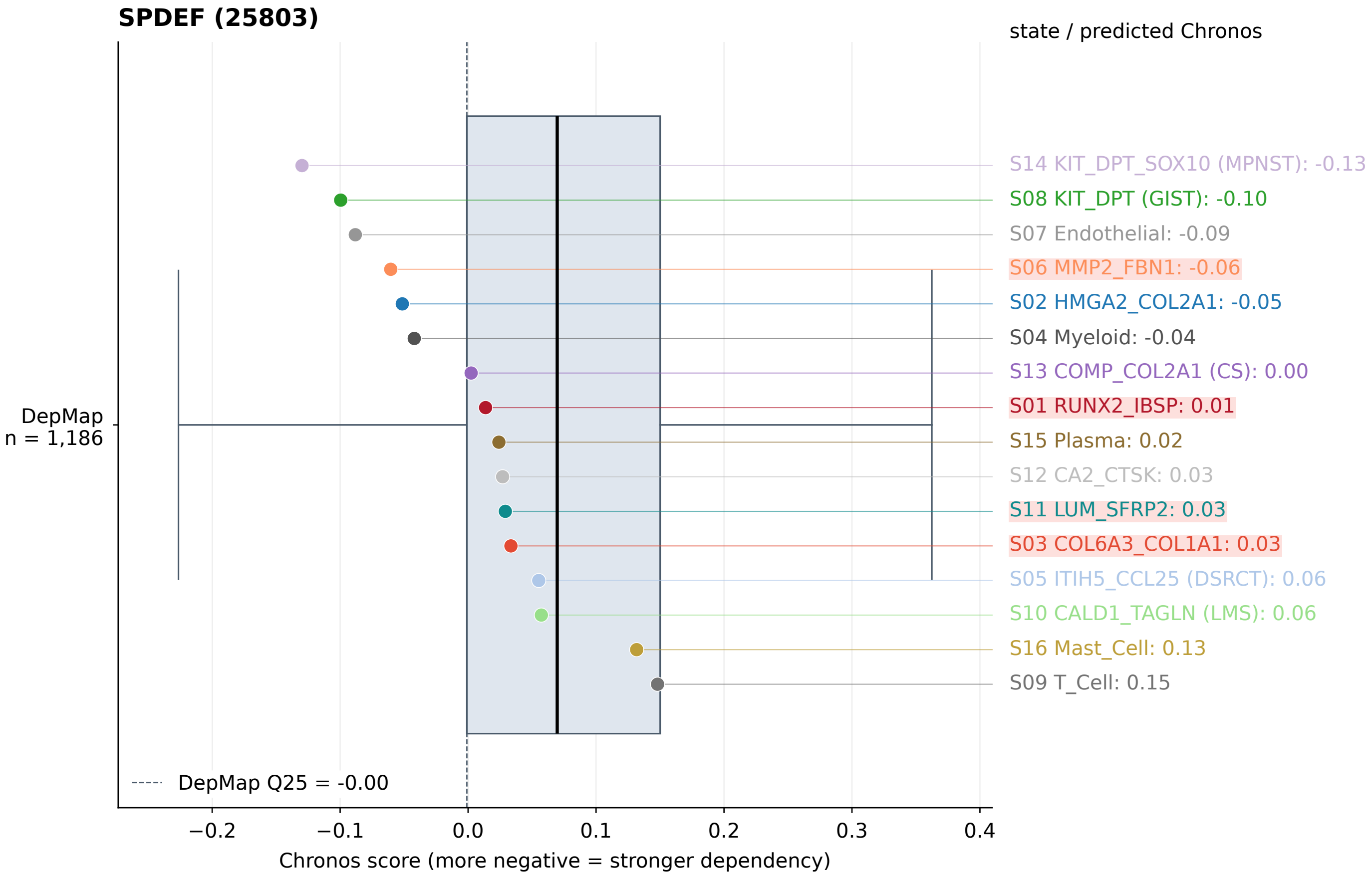

SPDEF (25803)
state / predicted Chronos
S14 KIT_DPT_SOX10 (MPNST): -0.13
S08 KIT_DPT (GIST): -0.10
S07 Endothelial: -0.09
S06 MMP2_FBN1: -0.06
S02 HMGA2_COL2A1: -0.05
S04 Myeloid: -0.04
S13 COMP_COL2A1 (CS): 0.00
S01 RUNX2_IBSP: 0.01
S15 Plasma: 0.02
S12 CA2_CTSK: 0.03
S11 LUM_SFRP2: 0.03
S03 COL6A3_COL1A1: 0.03
S05 ITIH5_CCL25 (DSRCT): 0.06
S10 CALD1_TAGLN (LMS): 0.06
S16 Mast_Cell: 0.13
S09 T_Cell: 0.15
DepMap
n = 1,186
DepMap Q25 = -0.00
−0.2 −0.1 0.0 0.1 0.2 0.3 0.4
Chronos score (more negative = stronger dependency)

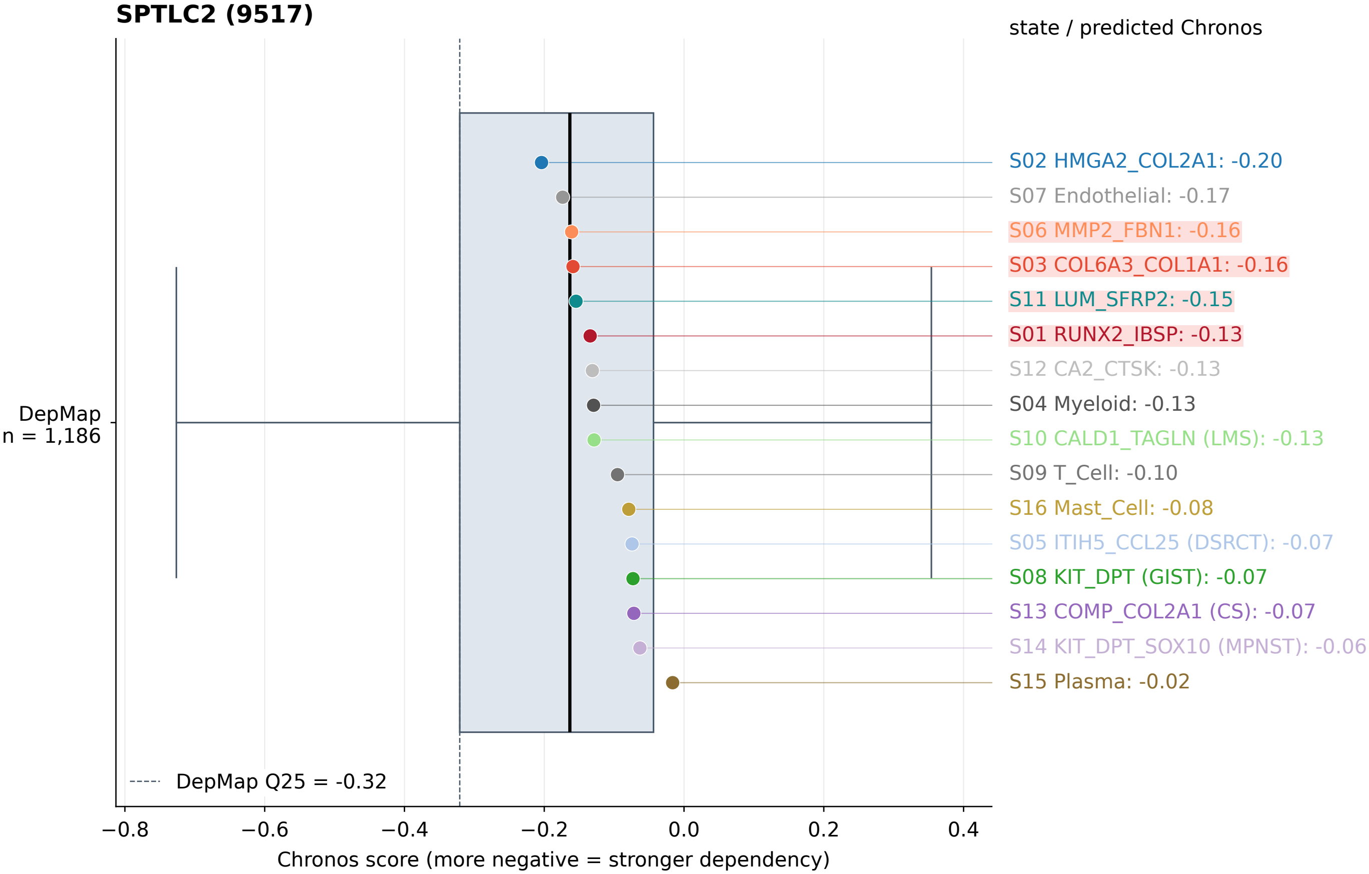

SPTLC2 (9517)
state / predicted Chronos
S02 HMGA2_COL2A1: -0.20
S07 Endothelial: -0.17
S06 MMP2_FBN1: -0.16
S03 COL6A3_COL1A1: -0.16
S11 LUM_SFRP2: -0.15
S01 RUNX2_IBSP: -0.13
S12 CA2_CTSK: -0.13
S04 Myeloid: -0.13
S10 CALD1_TAGLN (LMS): -0.13
S09 T_Cell: -0.10
S16 Mast_Cell: -0.08
S05 ITIH5_CCL25 (DSRCT): -0.07
S08 KIT_DPT (GIST): -0.07
S13 COMP_COL2A1 (CS): -0.07
S14 KIT_DPT_SOX10 (MPNST): -0.06
S15 Plasma: -0.02
DepMap
n = 1,186
DepMap Q25 = -0.32
−0.8
−0.6
−0.4
−0.2
0.0
0.2
0.4
Chronos score (more negative = stronger dependency)

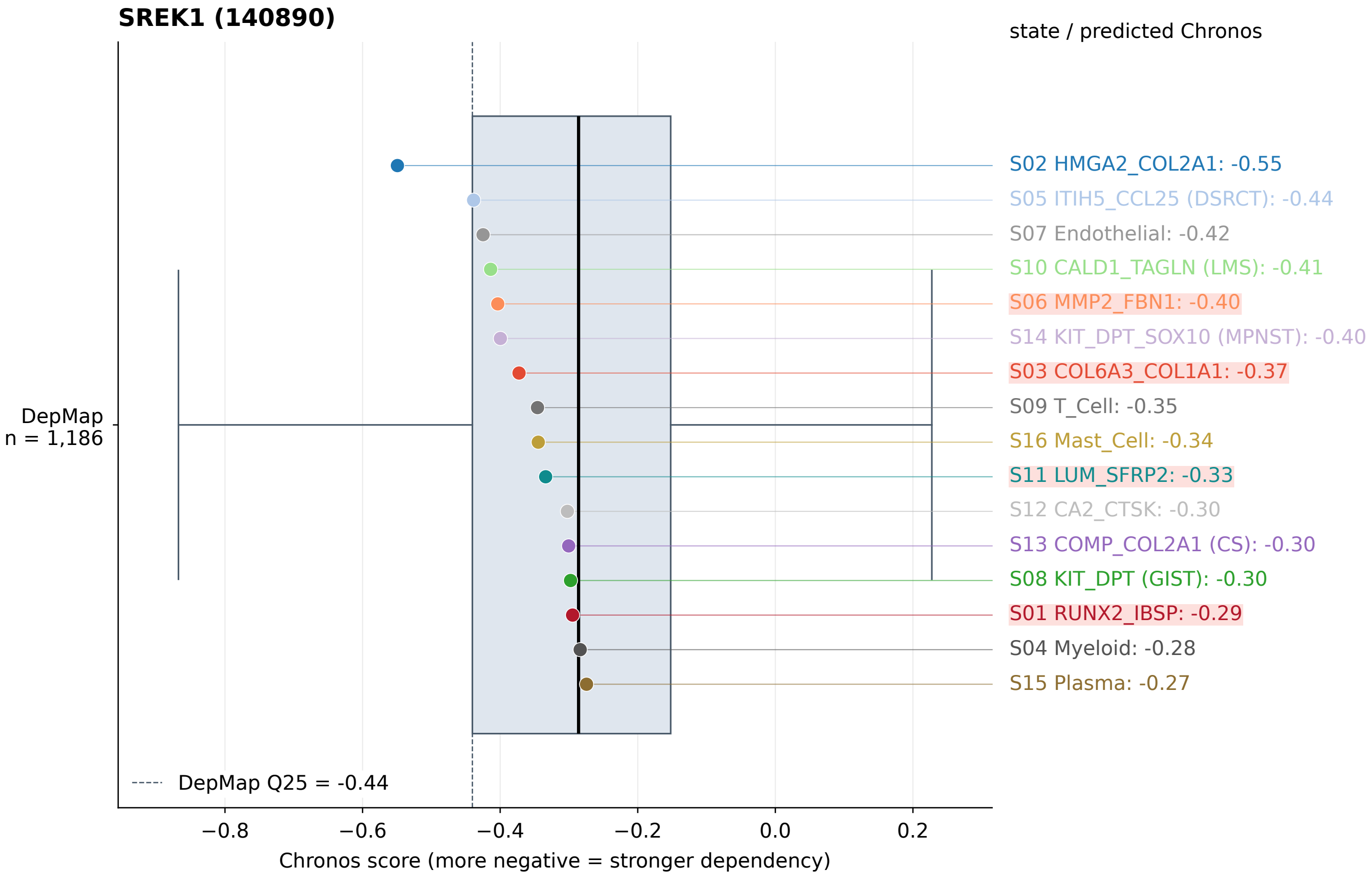

SREK1 (140890)
state / predicted Chronos
S02 HMGA2_COL2A1: -0.55
S05 ITIH5_CCL25 (DSRCT): -0.44
S07 Endothelial: -0.42
S10 CALD1_TAGLN (LMS): -0.41
S06 MMP2_FBN1: -0.40
S14 KIT_DPT_SOX10 (MPNST): -0.40
S03 COL6A3_COL1A1: -0.37
S09 T_Cell: -0.35
S16 Mast_Cell: -0.34
S11 LUM_SFRP2: -0.33
S12 CA2_CTSK: -0.30
S13 COMP_COL2A1 (CS): -0.30
S08 KIT_DPT (GIST): -0.30
S01 RUNX2_IBSP: -0.29
S04 Myeloid: -0.28
S15 Plasma: -0.27
DepMap
n = 1,186
DepMap Q25 = -0.44
−0.8 −0.6 −0.4 −0.2 0.0 0.2
Chronos score (more negative = stronger dependency)

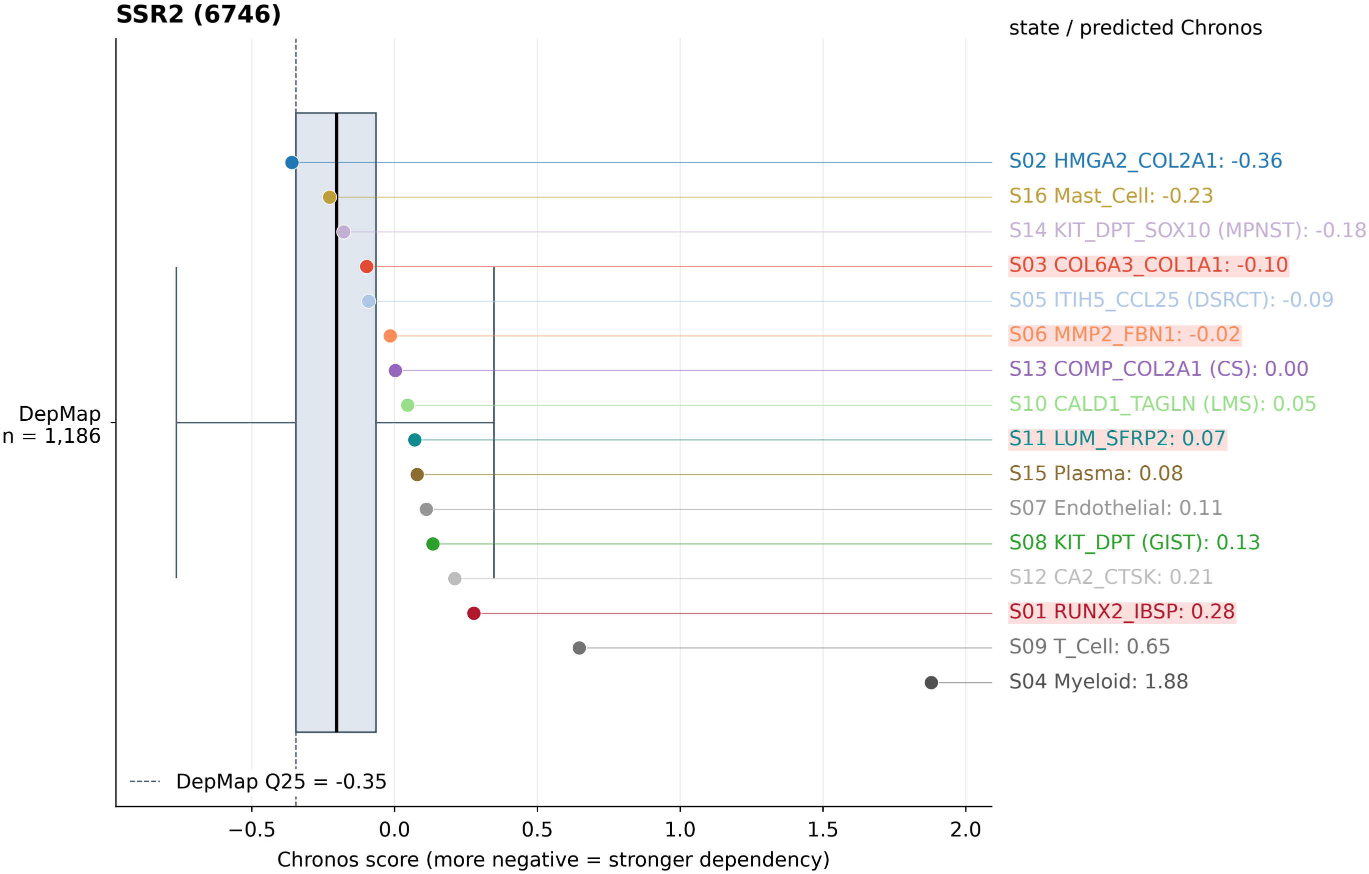

SSR2 (6746)
state / predicted Chronos
S02 HMGA2_COL2A1: -0.36
S16 Mast_Cell: -0.23
S14 KIT_DPT_SOX10 (MPNST): -0.18
S03 COL6A3_COL1A1: -0.10
S05 ITIH5_CCL25 (DSRCT): -0.09
S06 MMP2_FBN1: -0.02
S13 COMP_COL2A1 (CS): 0.00
S10 CALD1_TAGLN (LMS): 0.05
S11 LUM_SFRP2: 0.07
S15 Plasma: 0.08
S07 Endothelial: 0.11
S08 KIT_DPT (GIST): 0.13
S12 CA2_CTSK: 0.21
S01 RUNX2_IBSP: 0.28
S09 T_Cell: 0.65
S04 Myeloid: 1.88
DepMap
n = 1,186
DepMap Q25 = -0.35
−0.5
0.0
0.5
1.0
1.5
2.0
Chronos score (more negative = stronger dependency)

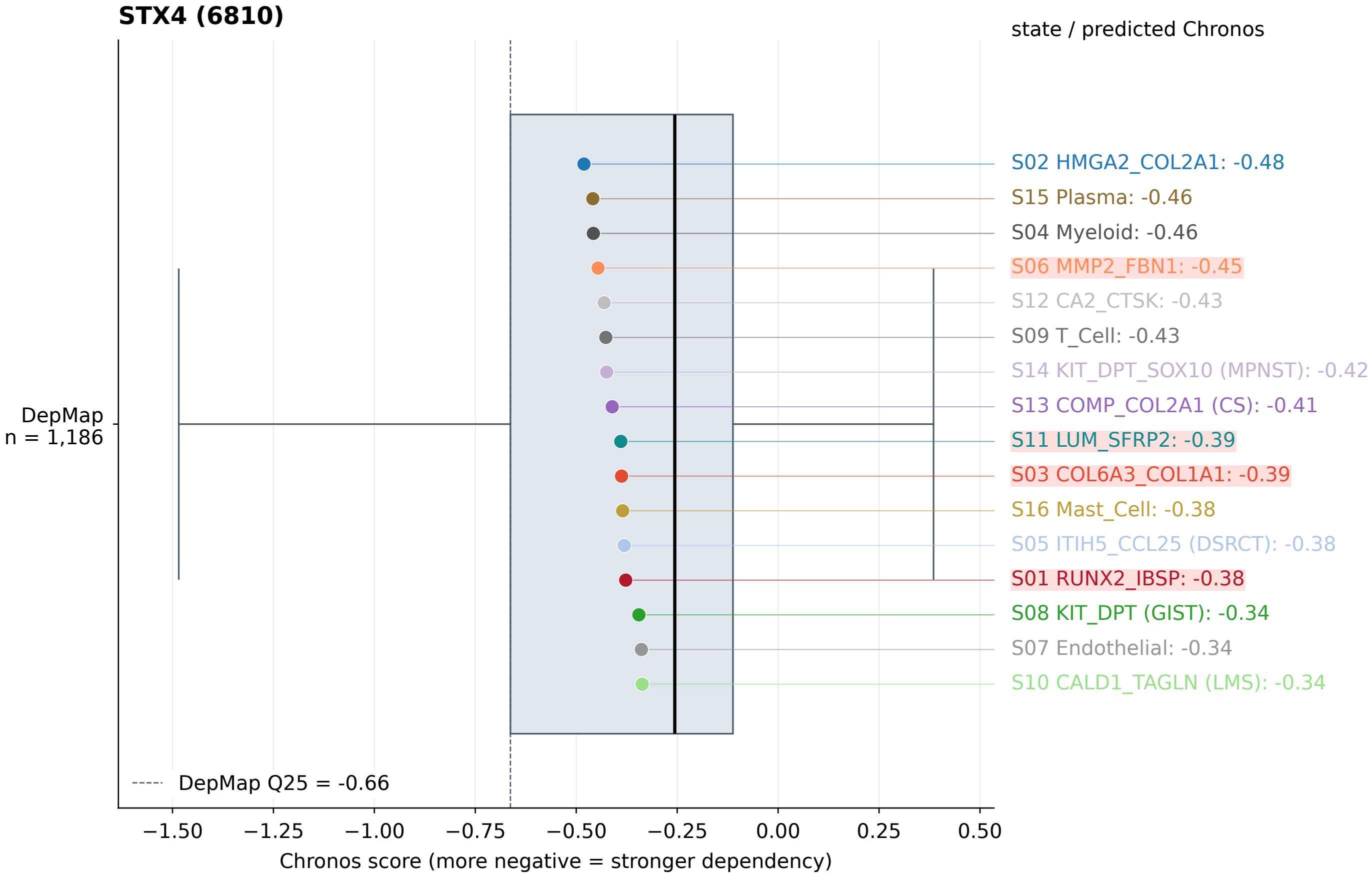

STX4 (6810)
state / predicted Chronos
S02 HMGA2_COL2A1: -0.48
S15 Plasma: -0.46
S04 Myeloid: -0.46
S06 MMP2_FBN1: -0.45
S12 CA2_CTSK: -0.43
S09 T_Cell: -0.43
S14 KIT_DPT_SOX10 (MPNST): -0.42
S13 COMP_COL2A1 (CS): -0.41
S11 LUM_SFRP2: -0.39
S03 COL6A3_COL1A1: -0.39
S16 Mast_Cell: -0.38
S05 ITIH5_CCL25 (DSRCT): -0.38
S01 RUNX2_IBSP: -0.38
S08 KIT_DPT (GIST): -0.34
S07 Endothelial: -0.34
S10 CALD1_TAGLN (LMS): -0.34
DepMap
n = 1,186
DepMap Q25 = -0.66
−1.50 −1.25 −1.00 −0.75 −0.50 −0.25 0.00 0.25 0.50
Chronos score (more negative = stronger dependency)

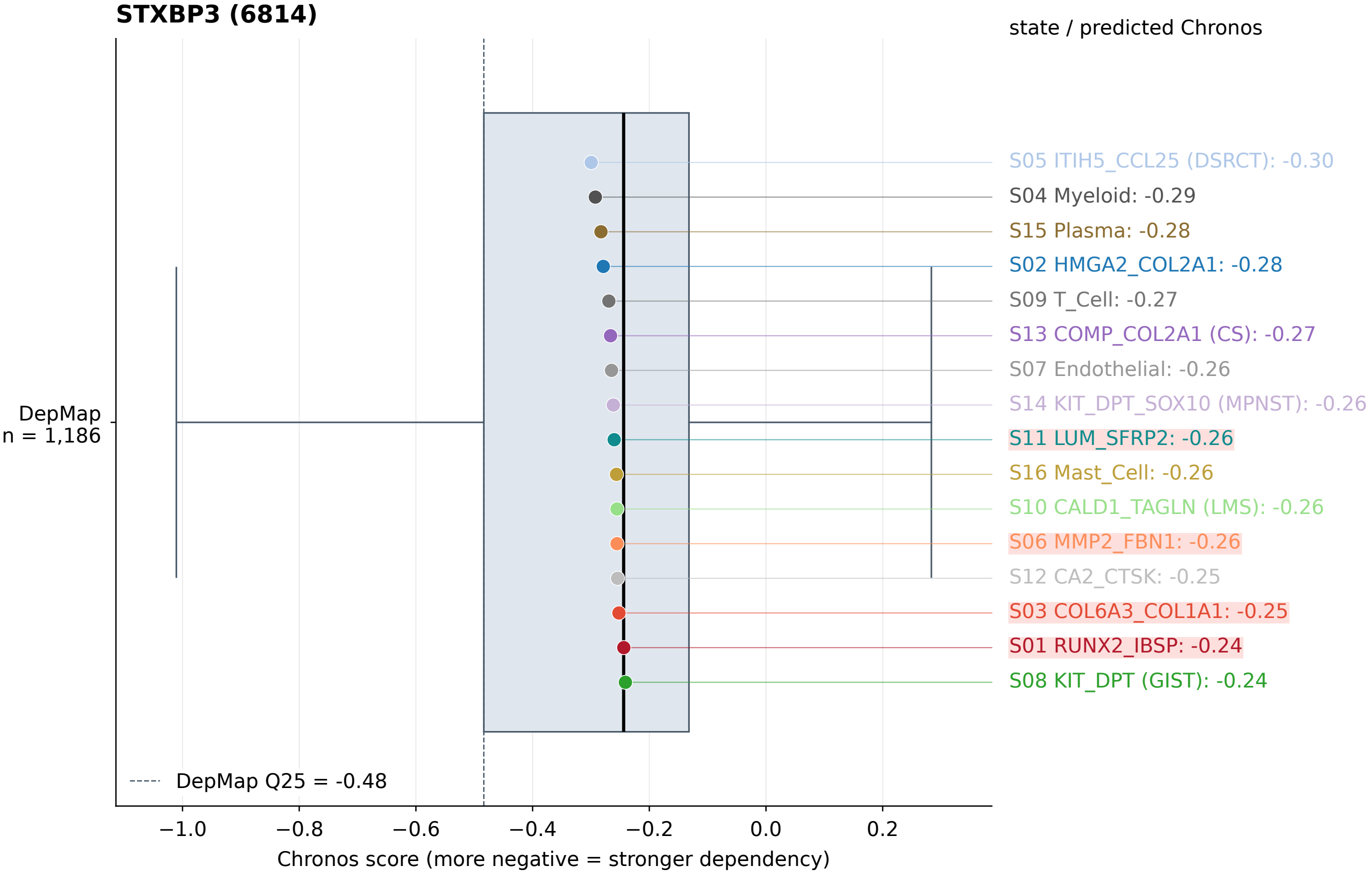

STXBP3 (6814)
state / predicted Chronos
S05 ITIH5_CCL25 (DSRCT): -0.30
S04 Myeloid: -0.29
S15 Plasma: -0.28
S02 HMGA2_COL2A1: -0.28
S09 T_Cell: -0.27
S13 COMP_COL2A1 (CS): -0.27
S07 Endothelial: -0.26
S14 KIT_DPT_SOX10 (MPNST): -0.26
S11 LUM_SFRP2: -0.26
S16 Mast_Cell: -0.26
S10 CALD1_TAGLN (LMS): -0.26
S06 MMP2_FBN1: -0.26
S12 CA2_CTSK: -0.25
S03 COL6A3_COL1A1: -0.25
S01 RUNX2_IBSP: -0.24
S08 KIT_DPT (GIST): -0.24
DepMap
n = 1,186
DepMap Q25 = -0.48
−1.0 −0.8 −0.6 −0.4 −0.2 0.0 0.2
Chronos score (more negative = stronger dependency)

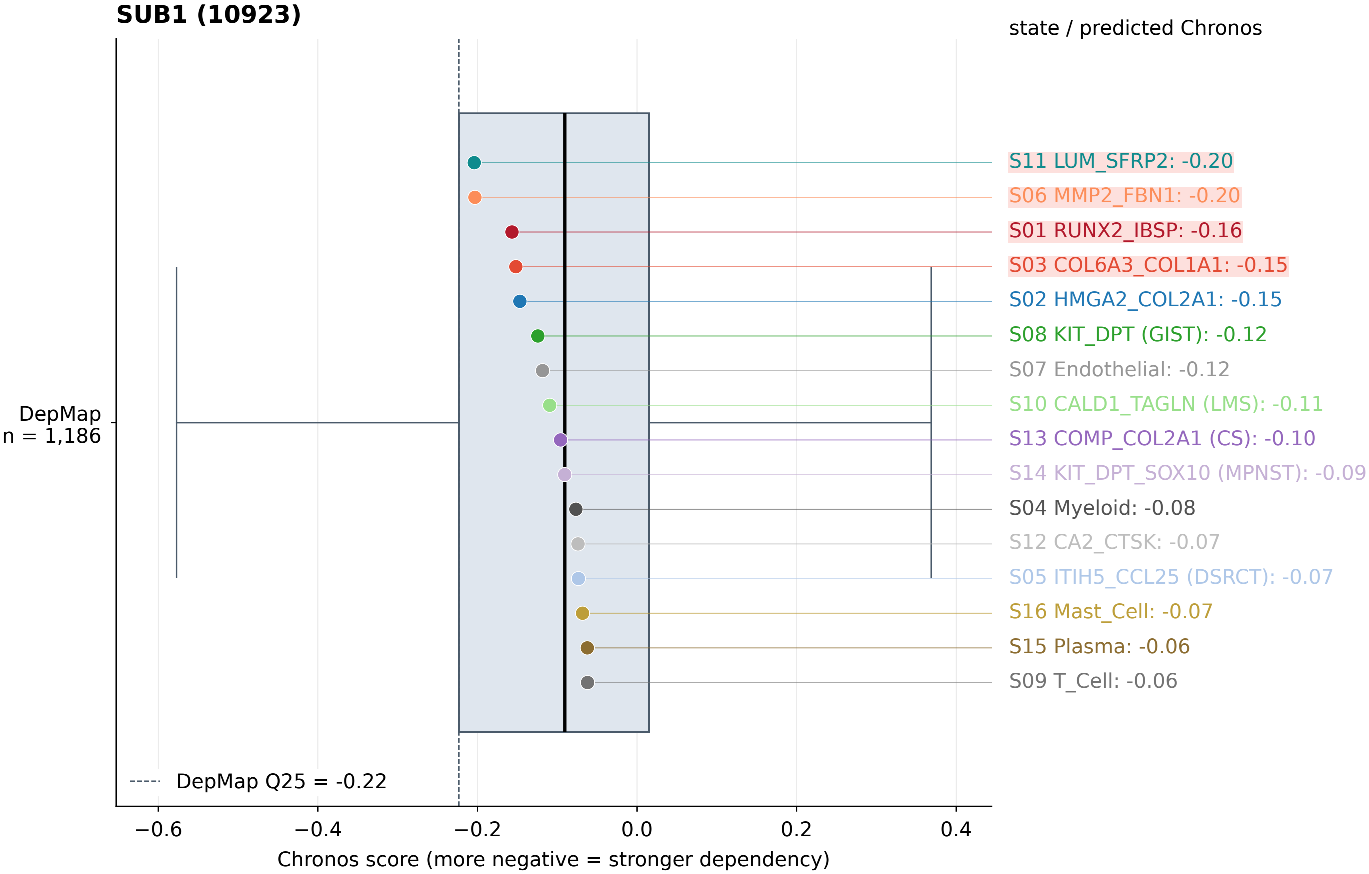

SUB1 (10923)
state / predicted Chronos
S11 LUM_SFRP2: -0.20
S06 MMP2_FBN1: -0.20
S01 RUNX2_IBSP: -0.16
S03 COL6A3_COL1A1: -0.15
S02 HMGA2_COL2A1: -0.15
S08 KIT_DPT (GIST): -0.12
S07 Endothelial: -0.12
S10 CALD1_TAGLN (LMS): -0.11
S13 COMP_COL2A1 (CS): -0.10
S14 KIT_DPT_SOX10 (MPNST): -0.09
S04 Myeloid: -0.08
S12 CA2_CTSK: -0.07
S05 ITIH5_CCL25 (DSRCT): -0.07
S16 Mast_Cell: -0.07
S15 Plasma: -0.06
S09 T_Cell: -0.06
DepMap
n = 1,186
DepMap Q25 = -0.22
−0.6
−0.4
−0.2
0.0
0.2
0.4
Chronos score (more negative = stronger dependency)

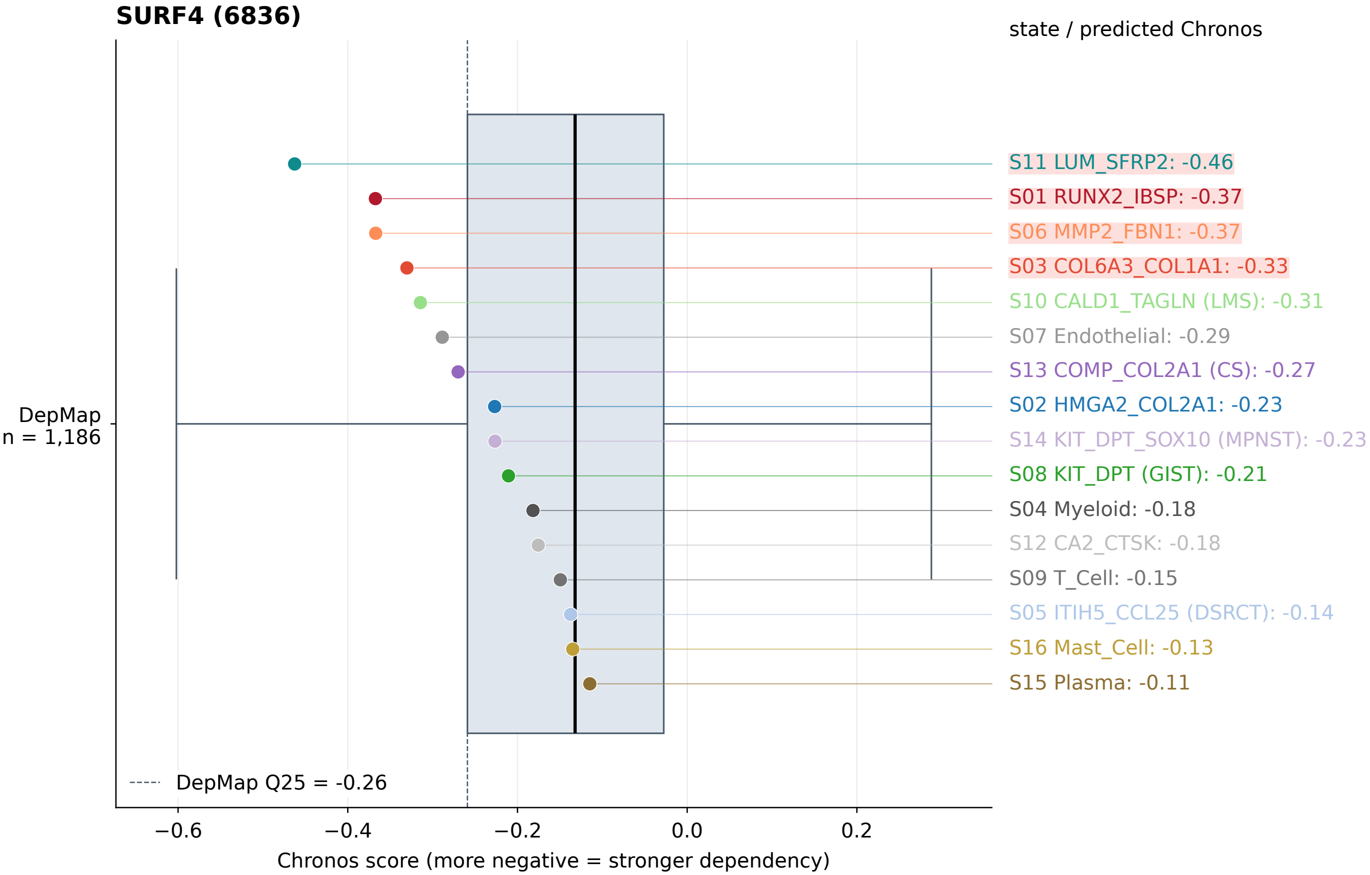

SURF4 (6836)
state / predicted Chronos
S11 LUM_SFRP2: -0.46
S01 RUNX2_IBSP: -0.37
S06 MMP2_FBN1: -0.37
S03 COL6A3_COL1A1: -0.33
S10 CALD1_TAGLN (LMS): -0.31
S07 Endothelial: -0.29
S13 COMP_COL2A1 (CS): -0.27
S02 HMGA2_COL2A1: -0.23
S14 KIT_DPT_SOX10 (MPNST): -0.23
S08 KIT_DPT (GIST): -0.21
S04 Myeloid: -0.18
S12 CA2_CTSK: -0.18
S09 T_Cell: -0.15
S05 ITIH5_CCL25 (DSRCT): -0.14
S16 Mast_Cell: -0.13
S15 Plasma: -0.11
DepMap
n = 1,186
DepMap Q25 = -0.26
−0.6
−0.4
−0.2
0.0
0.2
Chronos score (more negative = stronger dependency)

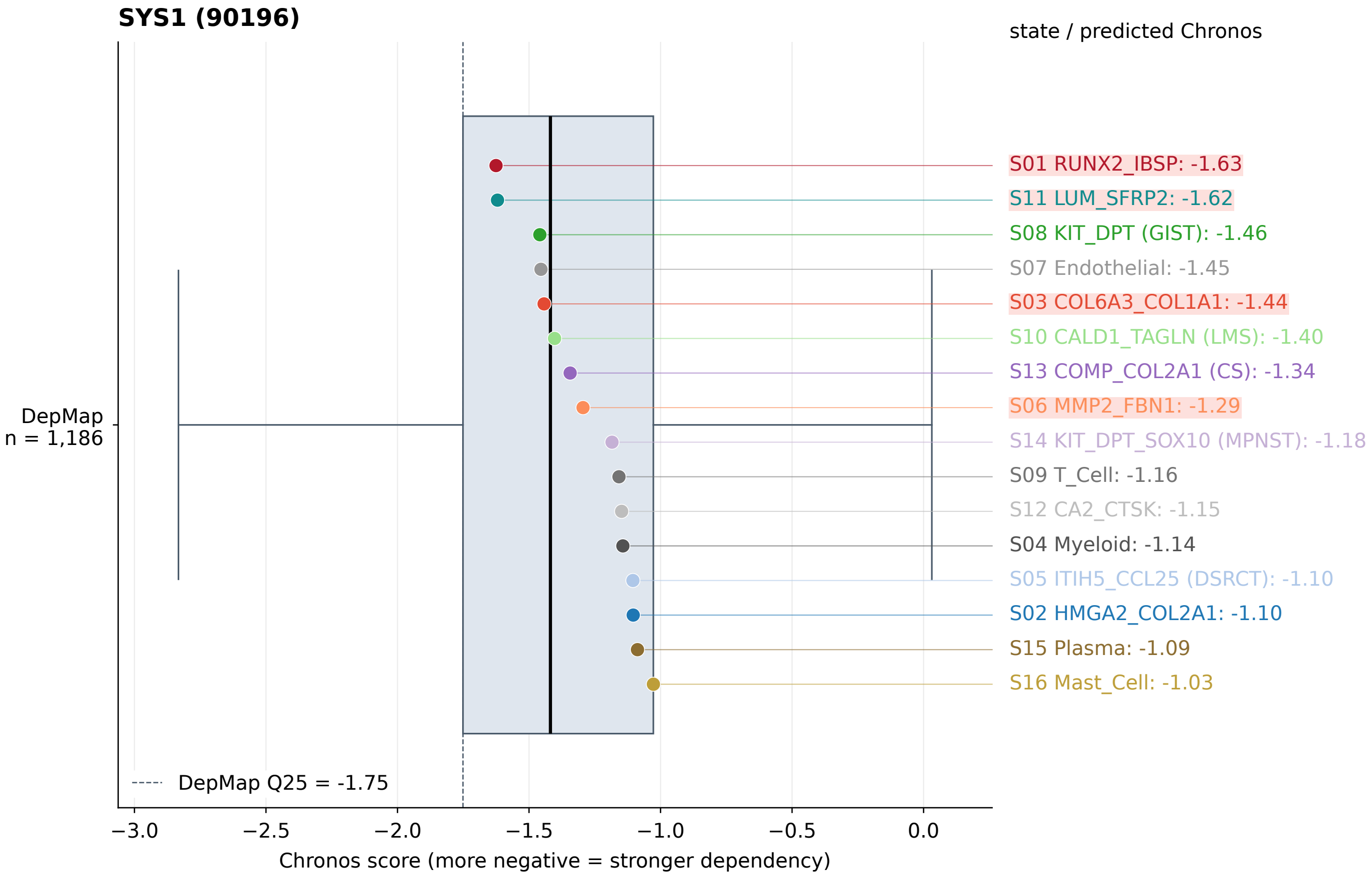

SYS1 (90196)
state / predicted Chronos
S01 RUNX2_IBSP: -1.63
S11 LUM_SFRP2: -1.62
S08 KIT_DPT (GIST): -1.46
S07 Endothelial: -1.45
S03 COL6A3_COL1A1: -1.44
S10 CALD1_TAGLN (LMS): -1.40
S13 COMP_COL2A1 (CS): -1.34
S06 MMP2_FBN1: -1.29
S14 KIT_DPT_SOX10 (MPNST): -1.18
S09 T_Cell: -1.16
S12 CA2_CTSK: -1.15
S04 Myeloid: -1.14
S05 ITIH5_CCL25 (DSRCT): -1.10
S02 HMGA2_COL2A1: -1.10
S15 Plasma: -1.09
S16 Mast_Cell: -1.03
DepMap
n = 1,186
DepMap Q25 = -1.75
−3.0 −2.5 −2.0 −1.5 −1.0 −0.5 0.0
Chronos score (more negative = stronger dependency)

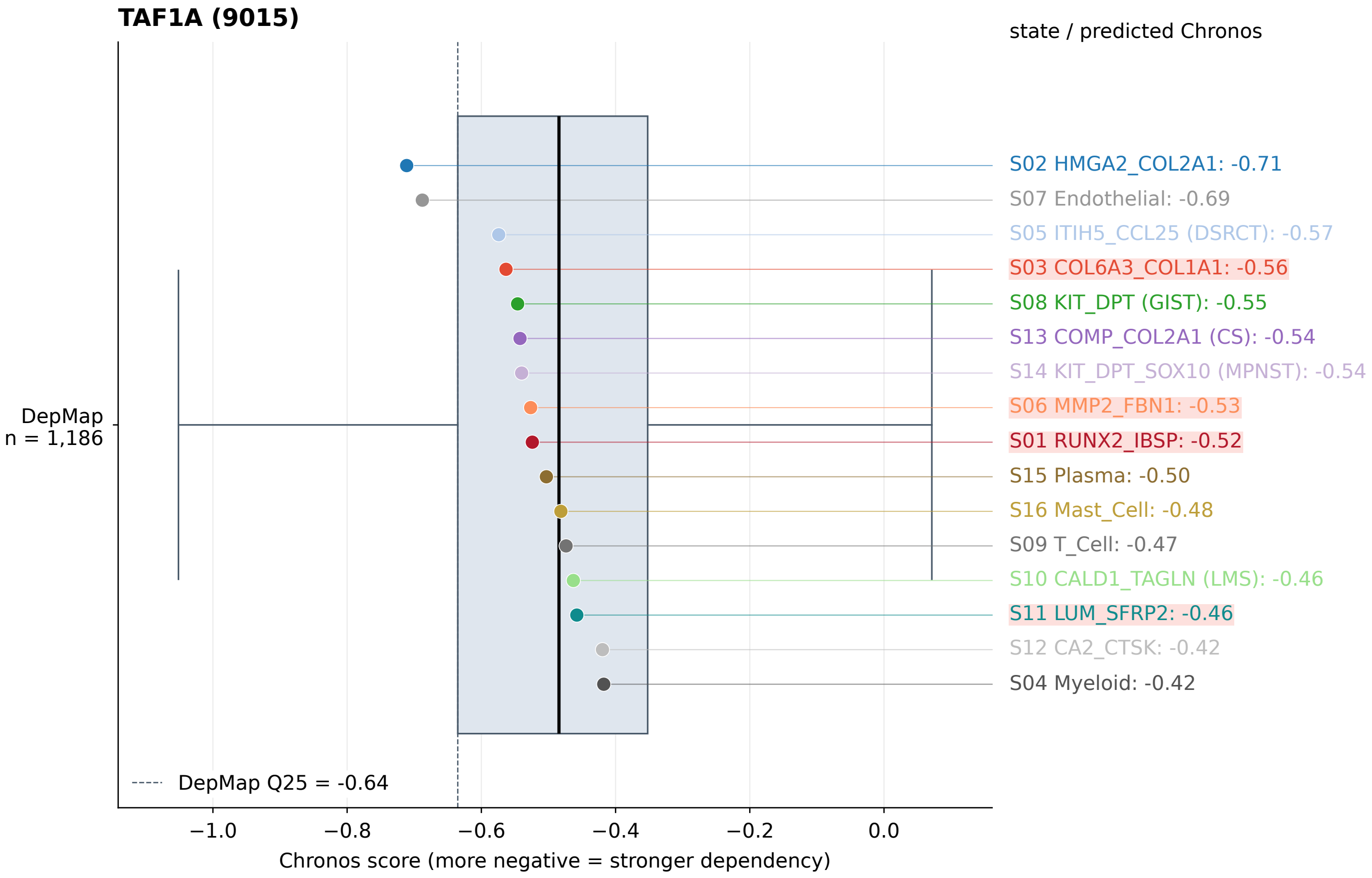

TAF1A (9015)
state / predicted Chronos
S02 HMGA2_COL2A1: -0.71
S07 Endothelial: -0.69
S05 ITIH5_CCL25 (DSRCT): -0.57
S03 COL6A3_COL1A1: -0.56
S08 KIT_DPT (GIST): -0.55
S13 COMP_COL2A1 (CS): -0.54
S14 KIT_DPT_SOX10 (MPNST): -0.54
S06 MMP2_FBN1: -0.53
S01 RUNX2_IBSP: -0.52
S15 Plasma: -0.50
S16 Mast_Cell: -0.48
S09 T_Cell: -0.47
S10 CALD1_TAGLN (LMS): -0.46
S11 LUM_SFRP2: -0.46
S12 CA2_CTSK: -0.42
S04 Myeloid: -0.42
DepMap
n = 1,186
DepMap Q25 = -0.64
−1.0
−0.8
−0.6
−0.4
−0.2
0.0
Chronos score (more negative = stronger dependency)

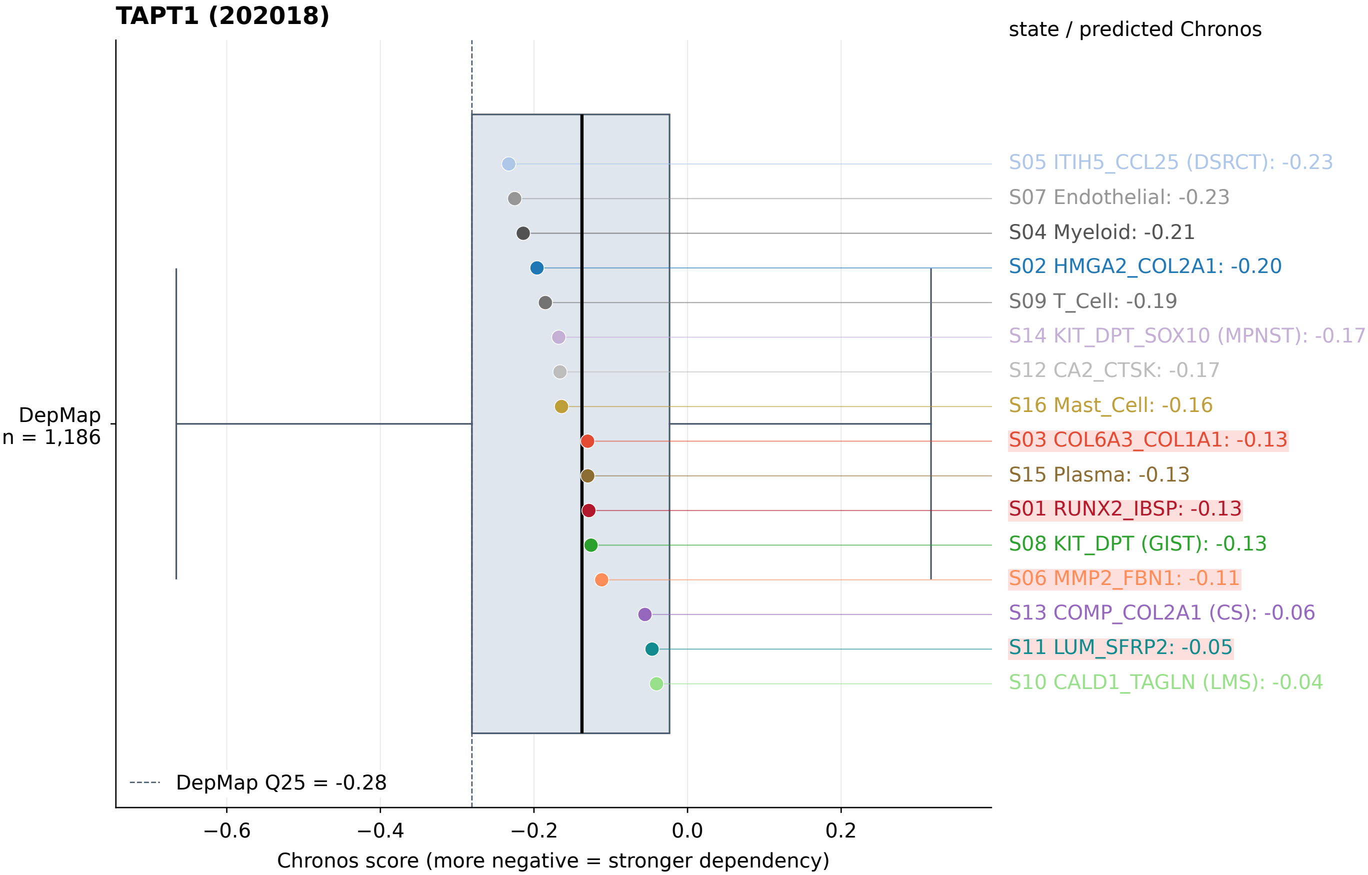

TAPT1 (202018)
state / predicted Chronos
S05 ITIH5_CCL25 (DSRCT): -0.23
S07 Endothelial: -0.23
S04 Myeloid: -0.21
S02 HMGA2_COL2A1: -0.20
S09 T_Cell: -0.19
S14 KIT_DPT_SOX10 (MPNST): -0.17
S12 CA2_CTSK: -0.17
S16 Mast_Cell: -0.16
S03 COL6A3_COL1A1: -0.13
S15 Plasma: -0.13
S01 RUNX2_IBSP: -0.13
S08 KIT_DPT (GIST): -0.13
S06 MMP2_FBN1: -0.11
S13 COMP_COL2A1 (CS): -0.06
S11 LUM_SFRP2: -0.05
S10 CALD1_TAGLN (LMS): -0.04
DepMap
n = 1,186
DepMap Q25 = -0.28
−0.6
−0.4
−0.2
0.0
0.2
Chronos score (more negative = stronger dependency)

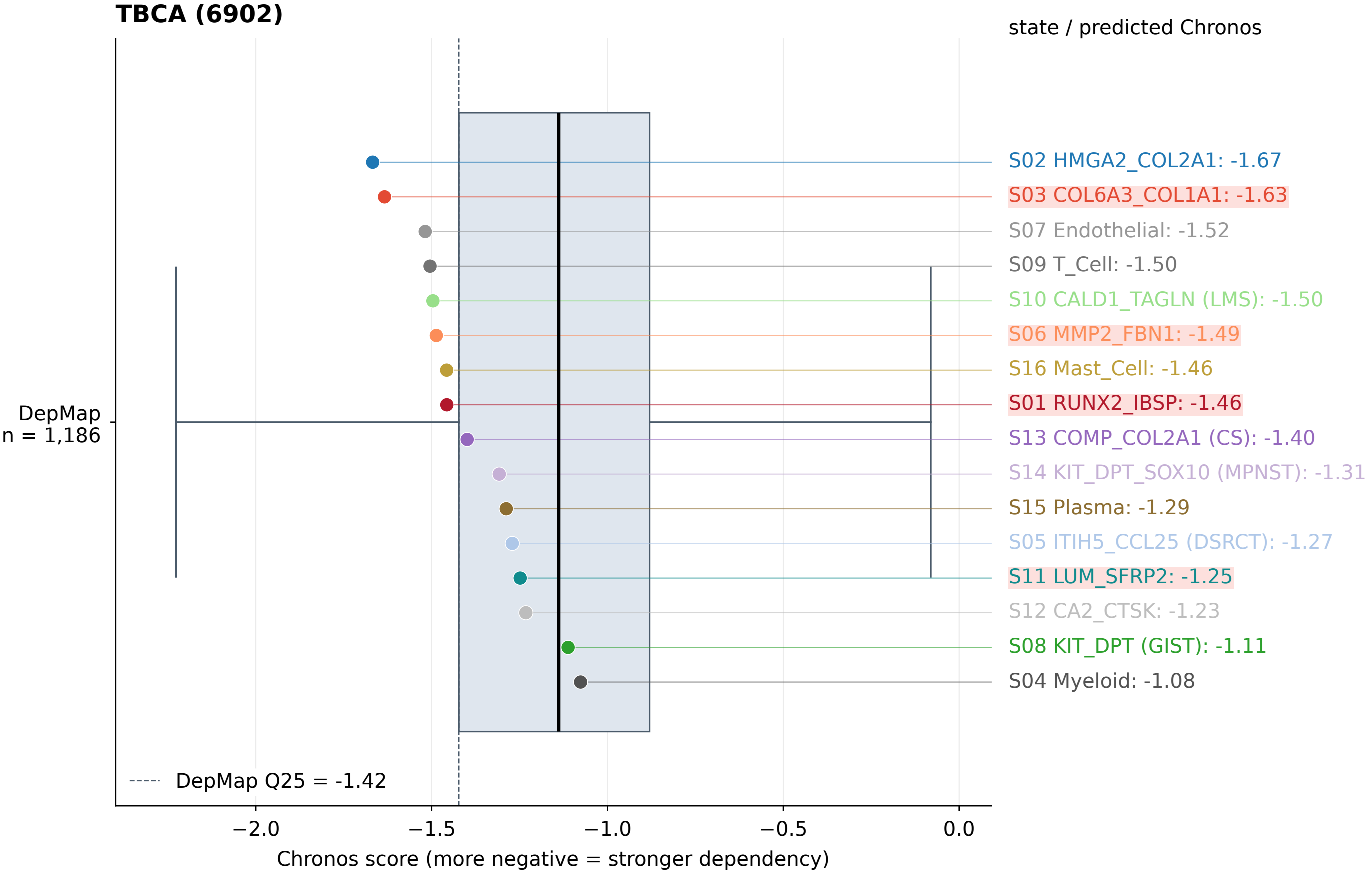

TBCA (6902)
state / predicted Chronos
S02 HMGA2_COL2A1: -1.67
S03 COL6A3_COL1A1: -1.63
S07 Endothelial: -1.52
S09 T_Cell: -1.50
S10 CALD1_TAGLN (LMS): -1.50
S06 MMP2_FBN1: -1.49
S16 Mast_Cell: -1.46
S01 RUNX2_IBSP: -1.46
S13 COMP_COL2A1 (CS): -1.40
S14 KIT_DPT_SOX10 (MPNST): -1.31
S15 Plasma: -1.29
S05 ITIH5_CCL25 (DSRCT): -1.27
S11 LUM_SFRP2: -1.25
S12 CA2_CTSK: -1.23
S08 KIT_DPT (GIST): -1.11
S04 Myeloid: -1.08
DepMap
n = 1,186
DepMap Q25 = -1.42
−2.0
−1.5
−1.0
−0.5
0.0
Chronos score (more negative = stronger dependency)

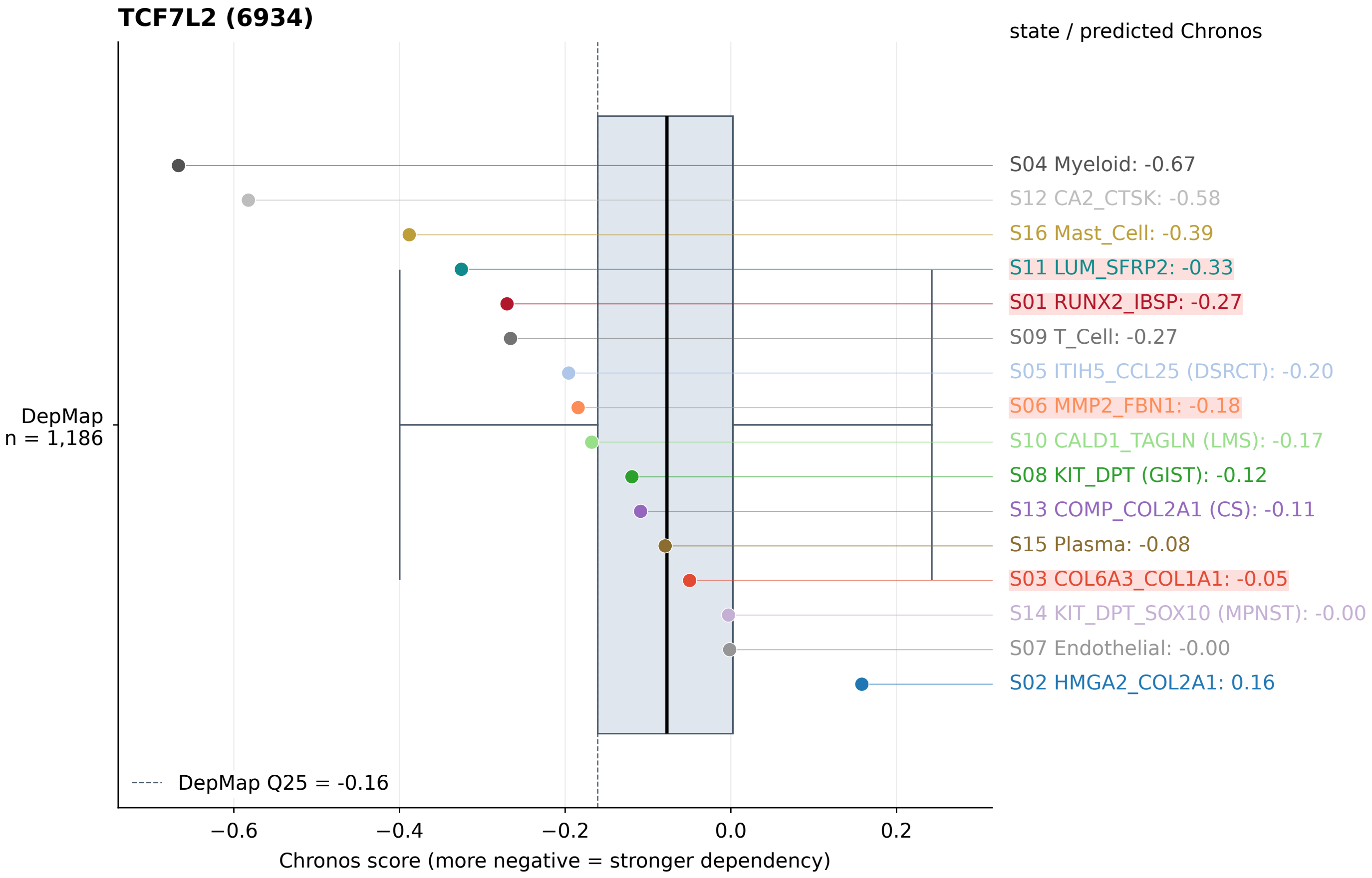

TCF7L2 (6934)
state / predicted Chronos
S04 Myeloid: -0.67
S12 CA2_CTSK: -0.58
S16 Mast_Cell: -0.39
S11 LUM_SFRP2: -0.33
S01 RUNX2_IBSP: -0.27
S09 T_Cell: -0.27
S05 ITIH5_CCL25 (DSRCT): -0.20
S06 MMP2_FBN1: -0.18
S10 CALD1_TAGLN (LMS): -0.17
S08 KIT_DPT (GIST): -0.12
S13 COMP_COL2A1 (CS): -0.11
S15 Plasma: -0.08
S03 COL6A3_COL1A1: -0.05
S14 KIT_DPT_SOX10 (MPNST): -0.00
S07 Endothelial: -0.00
S02 HMGA2_COL2A1: 0.16
DepMap
n = 1,186
DepMap Q25 = -0.16
−0.6
−0.4
−0.2
0.0
0.2
Chronos score (more negative = stronger dependency)

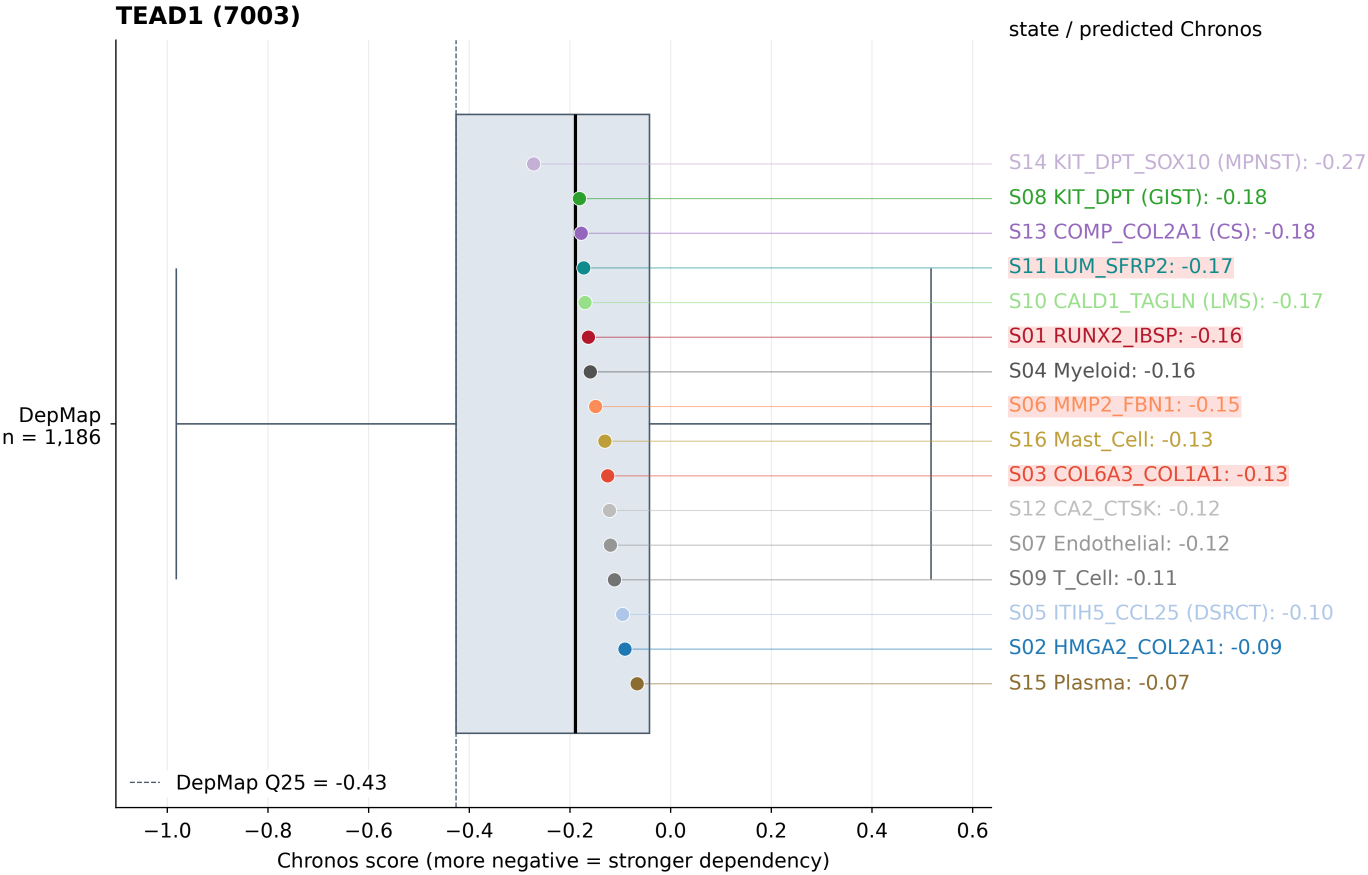

TEAD1 (7003)
state / predicted Chronos
S14 KIT_DPT_SOX10 (MPNST): -0.27
S08 KIT_DPT (GIST): -0.18
S13 COMP_COL2A1 (CS): -0.18
S11 LUM_SFRP2: -0.17
S10 CALD1_TAGLN (LMS): -0.17
S01 RUNX2_IBSP: -0.16
S04 Myeloid: -0.16
S06 MMP2_FBN1: -0.15
S16 Mast_Cell: -0.13
S03 COL6A3_COL1A1: -0.13
S12 CA2_CTSK: -0.12
S07 Endothelial: -0.12
S09 T_Cell: -0.11
S05 ITIH5_CCL25 (DSRCT): -0.10
S02 HMGA2_COL2A1: -0.09
S15 Plasma: -0.07
DepMap
n = 1,186
DepMap Q25 = -0.43
−1.0 −0.8 −0.6 −0.4 −0.2 0.0 0.2 0.4 0.6
Chronos score (more negative = stronger dependency)

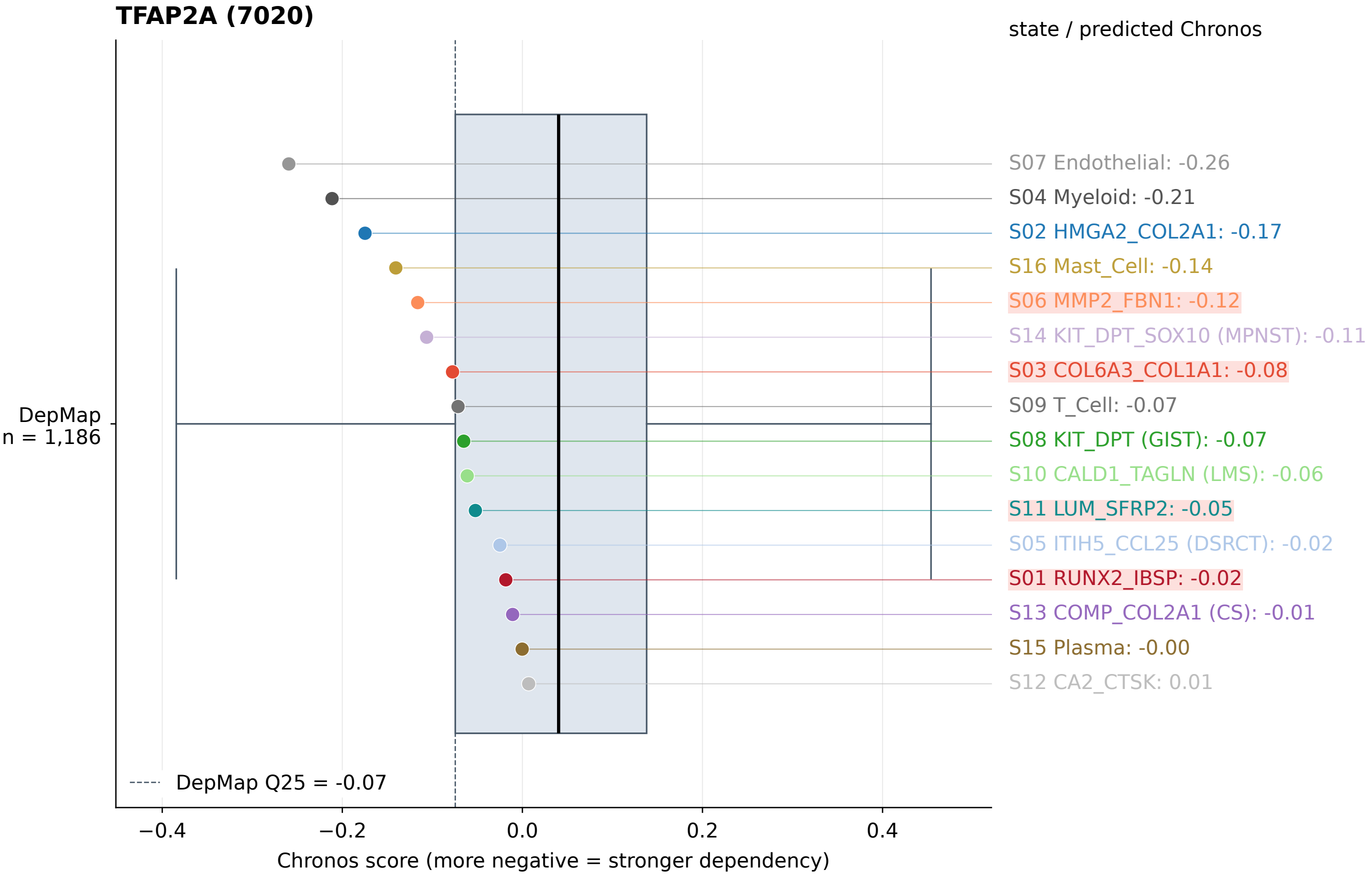

TFAP2A (7020)
state / predicted Chronos
S07 Endothelial: -0.26
S04 Myeloid: -0.21
S02 HMGA2_COL2A1: -0.17
S16 Mast_Cell: -0.14
S06 MMP2_FBN1: -0.12
S14 KIT_DPT_SOX10 (MPNST): -0.11
S03 COL6A3_COL1A1: -0.08
S09 T_Cell: -0.07
S08 KIT_DPT (GIST): -0.07
S10 CALD1_TAGLN (LMS): -0.06
S11 LUM_SFRP2: -0.05
S05 ITIH5_CCL25 (DSRCT): -0.02
S01 RUNX2_IBSP: -0.02
S13 COMP_COL2A1 (CS): -0.01
S15 Plasma: -0.00
S12 CA2_CTSK: 0.01
DepMap
n = 1,186
DepMap Q25 = -0.07
−0.4
−0.2
0.0
0.2
0.4
Chronos score (more negative = stronger dependency)

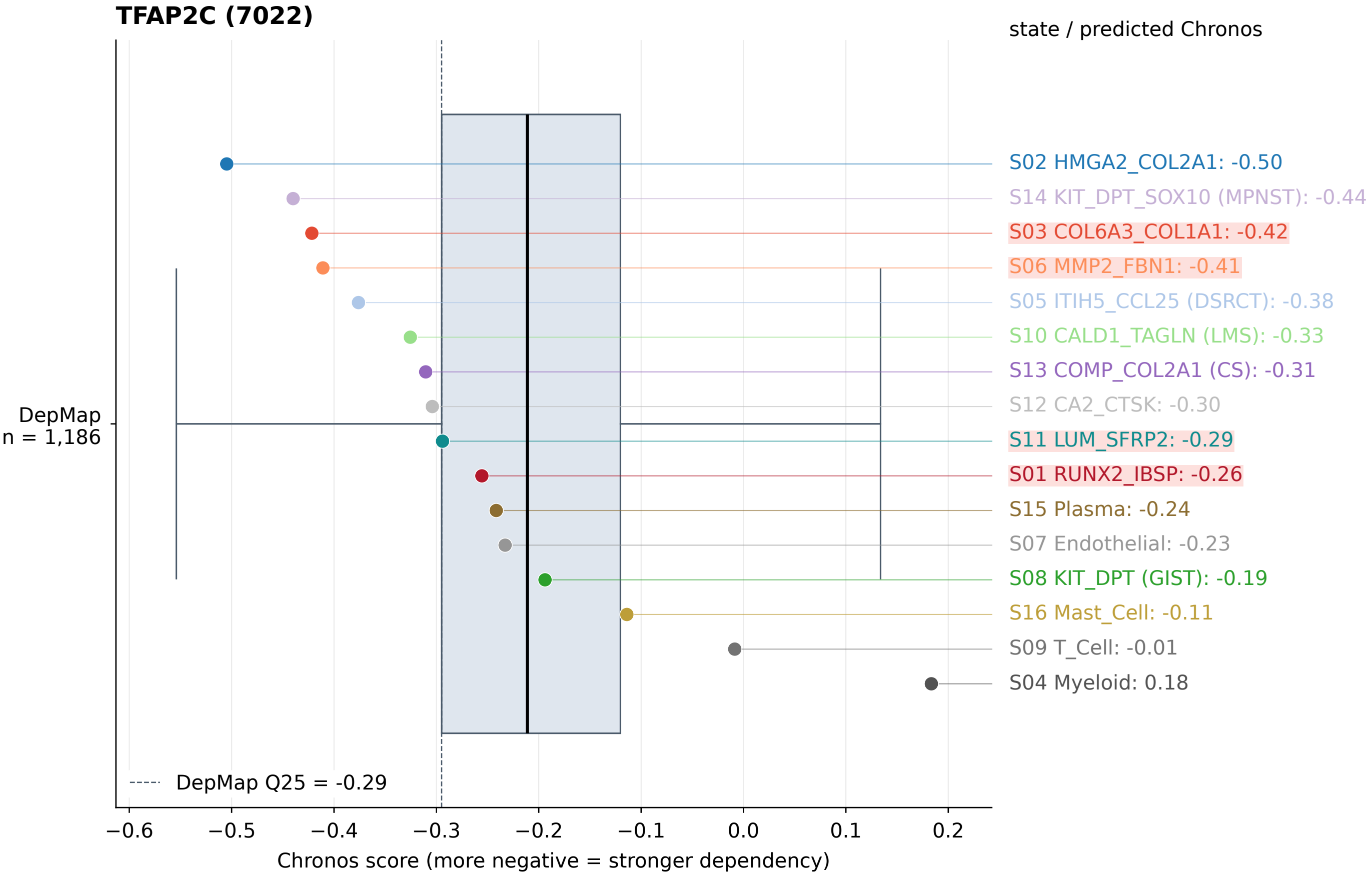

TFAP2C (7022)
state / predicted Chronos
S02 HMGA2_COL2A1: -0.50
S14 KIT_DPT_SOX10 (MPNST): -0.44
S03 COL6A3_COL1A1: -0.42
S06 MMP2_FBN1: -0.41
S05 ITIH5_CCL25 (DSRCT): -0.38
S10 CALD1_TAGLN (LMS): -0.33
S13 COMP_COL2A1 (CS): -0.31
S12 CA2_CTSK: -0.30
S11 LUM_SFRP2: -0.29
S01 RUNX2_IBSP: -0.26
S15 Plasma: -0.24
S07 Endothelial: -0.23
S08 KIT_DPT (GIST): -0.19
S16 Mast_Cell: -0.11
S09 T_Cell: -0.01
S04 Myeloid: 0.18
DepMap
n = 1,186
DepMap Q25 = -0.29
−0.6 −0.5 −0.4 −0.3 −0.2 −0.1 0.0 0.1 0.2
Chronos score (more negative = stronger dependency)

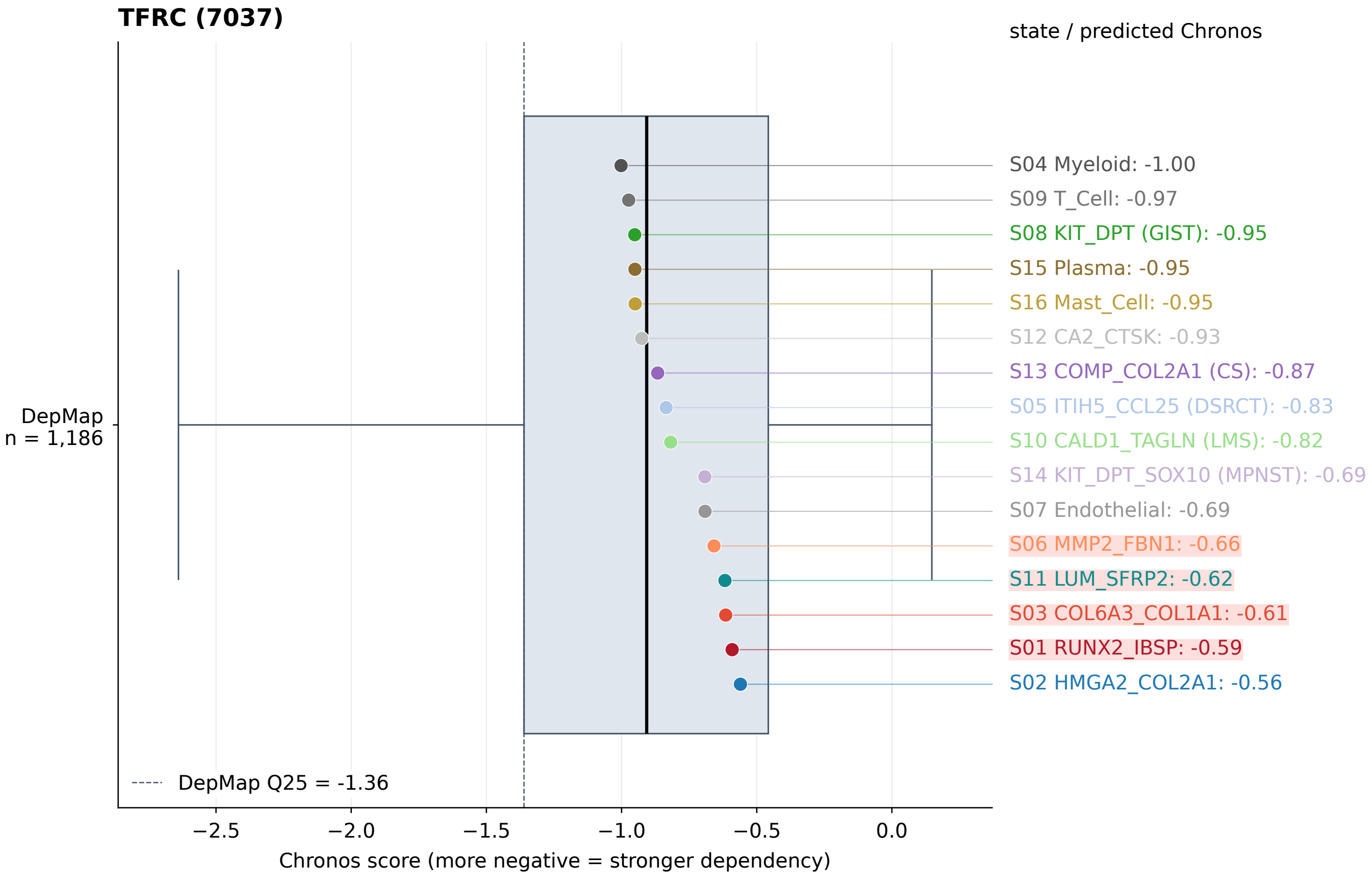

TFRC (7037)
state / predicted Chronos
S04 Myeloid: -1.00
S09 T_Cell: -0.97
S08 KIT_DPT (GIST): -0.95
S15 Plasma: -0.95
S16 Mast_Cell: -0.95
S12 CA2_CTSK: -0.93
S13 COMP_COL2A1 (CS): -0.87
S05 ITIH5_CCL25 (DSRCT): -0.83
S10 CALD1_TAGLN (LMS): -0.82
S14 KIT_DPT_SOX10 (MPNST): -0.69
S07 Endothelial: -0.69
S06 MMP2_FBN1: -0.66
S11 LUM_SFRP2: -0.62
S03 COL6A3_COL1A1: -0.61
S01 RUNX2_IBSP: -0.59
S02 HMGA2_COL2A1: -0.56
DepMap
n = 1,186
DepMap Q25 = -1.36
−2.5
−2.0
−1.5
−1.0
−0.5
0.0
Chronos score (more negative = stronger dependency)

### TIMM13 (26517)

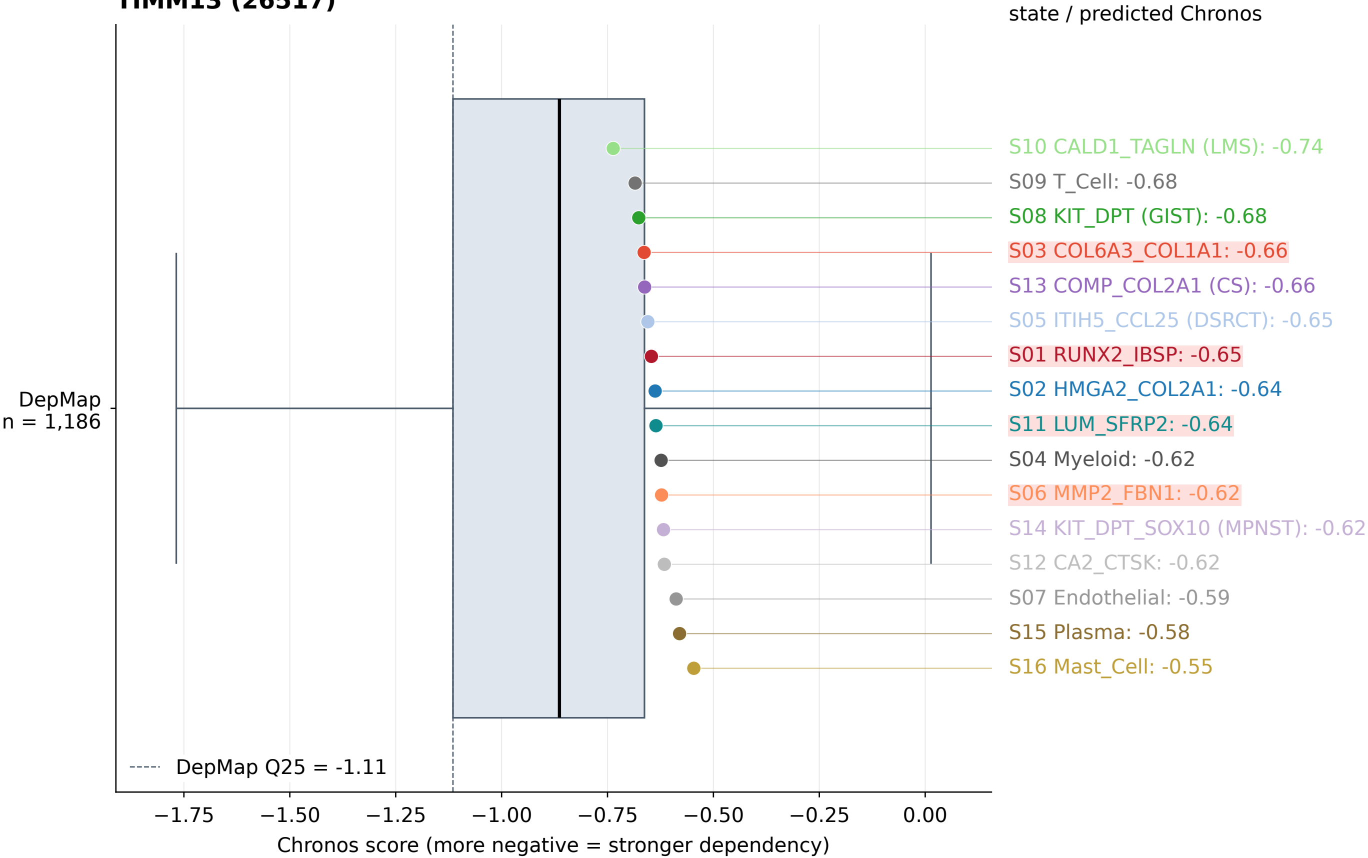

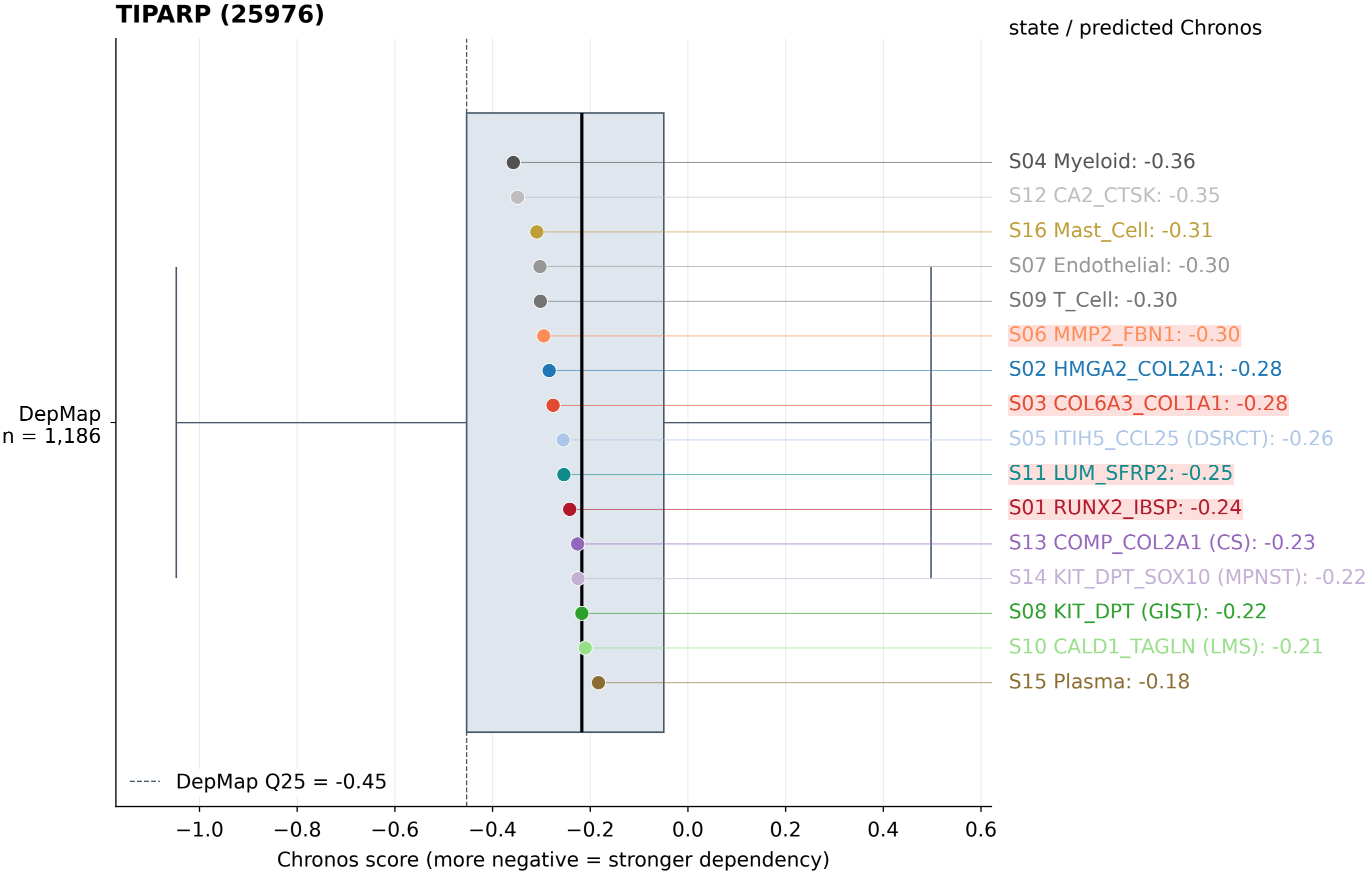

TIPARP (25976)
state / predicted Chronos
S04 Myeloid: -0.36
S12 CA2_CTSK: -0.35
S16 Mast_Cell: -0.31
S07 Endothelial: -0.30
S09 T_Cell: -0.30
S06 MMP2_FBN1: -0.30
S02 HMGA2_COL2A1: -0.28
S03 COL6A3_COL1A1: -0.28
S05 ITIH5_CCL25 (DSRCT): -0.26
S11 LUM_SFRP2: -0.25
S01 RUNX2_IBSP: -0.24
S13 COMP_COL2A1 (CS): -0.23
S14 KIT_DPT_SOX10 (MPNST): -0.22
S08 KIT_DPT (GIST): -0.22
S10 CALD1_TAGLN (LMS): -0.21
S15 Plasma: -0.18
DepMap
n = 1,186
DepMap Q25 = -0.45
−1.0
−0.8
−0.6
−0.4
−0.2
0.0
0.2
0.4
0.6
Chronos score (more negative = stronger dependency)

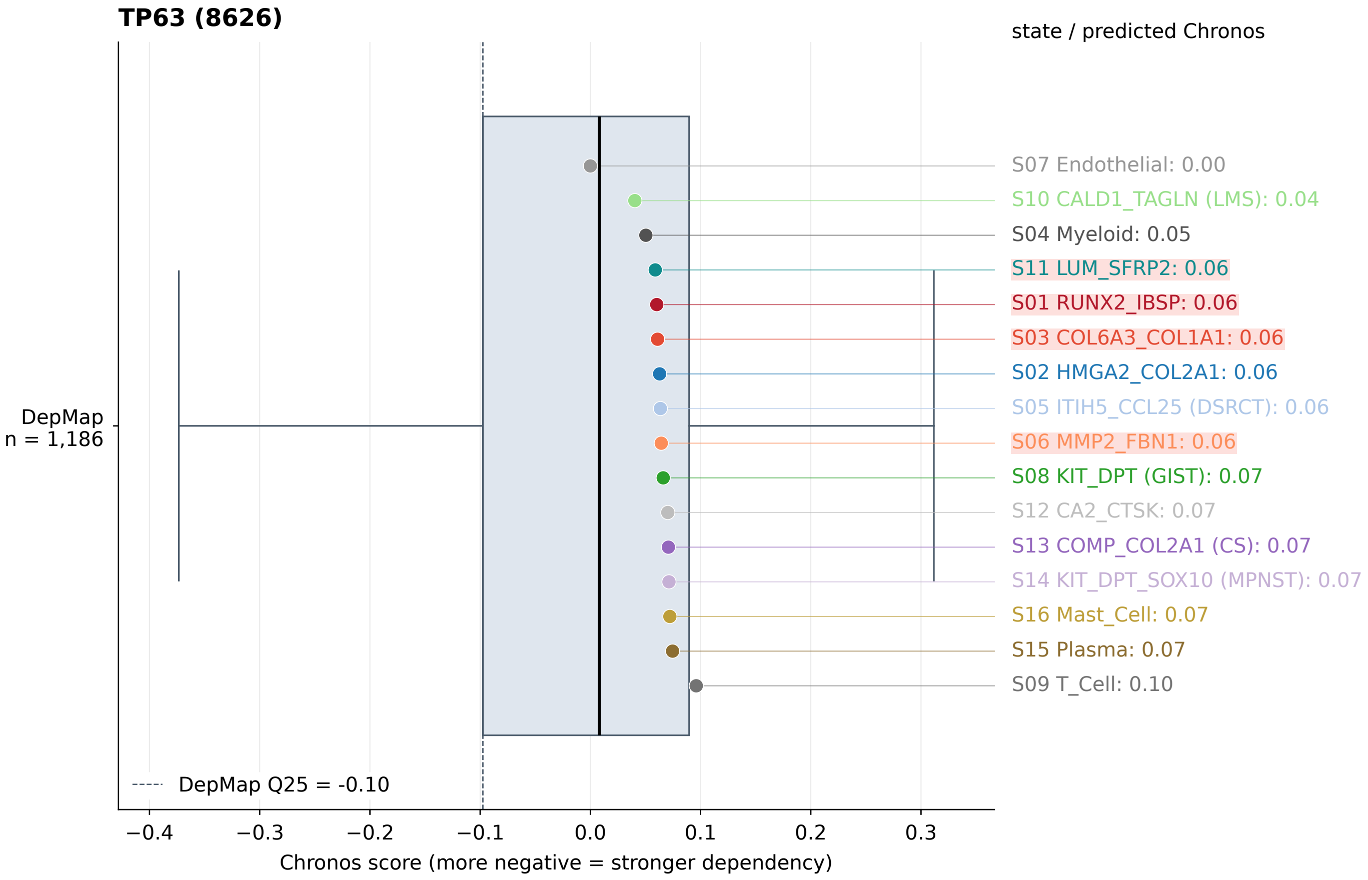

TP63 (8626)
state / predicted Chronos
S07 Endothelial: 0.00
S10 CALD1_TAGLN (LMS): 0.04
S04 Myeloid: 0.05
S11 LUM_SFRP2: 0.06
S01 RUNX2_IBSP: 0.06
S03 COL6A3_COL1A1: 0.06
S02 HMGA2_COL2A1: 0.06
S05 ITIH5_CCL25 (DSRCT): 0.06
S06 MMP2_FBN1: 0.06
S08 KIT_DPT (GIST): 0.07
S12 CA2_CTSK: 0.07
S13 COMP_COL2A1 (CS): 0.07
S14 KIT_DPT_SOX10 (MPNST): 0.07
S16 Mast_Cell: 0.07
S15 Plasma: 0.07
S09 T_Cell: 0.10
DepMap
n = 1,186
DepMap Q25 = -0.10
−0.4 −0.3 −0.2 −0.1 0.0 0.1 0.2 0.3
Chronos score (more negative = stronger dependency)

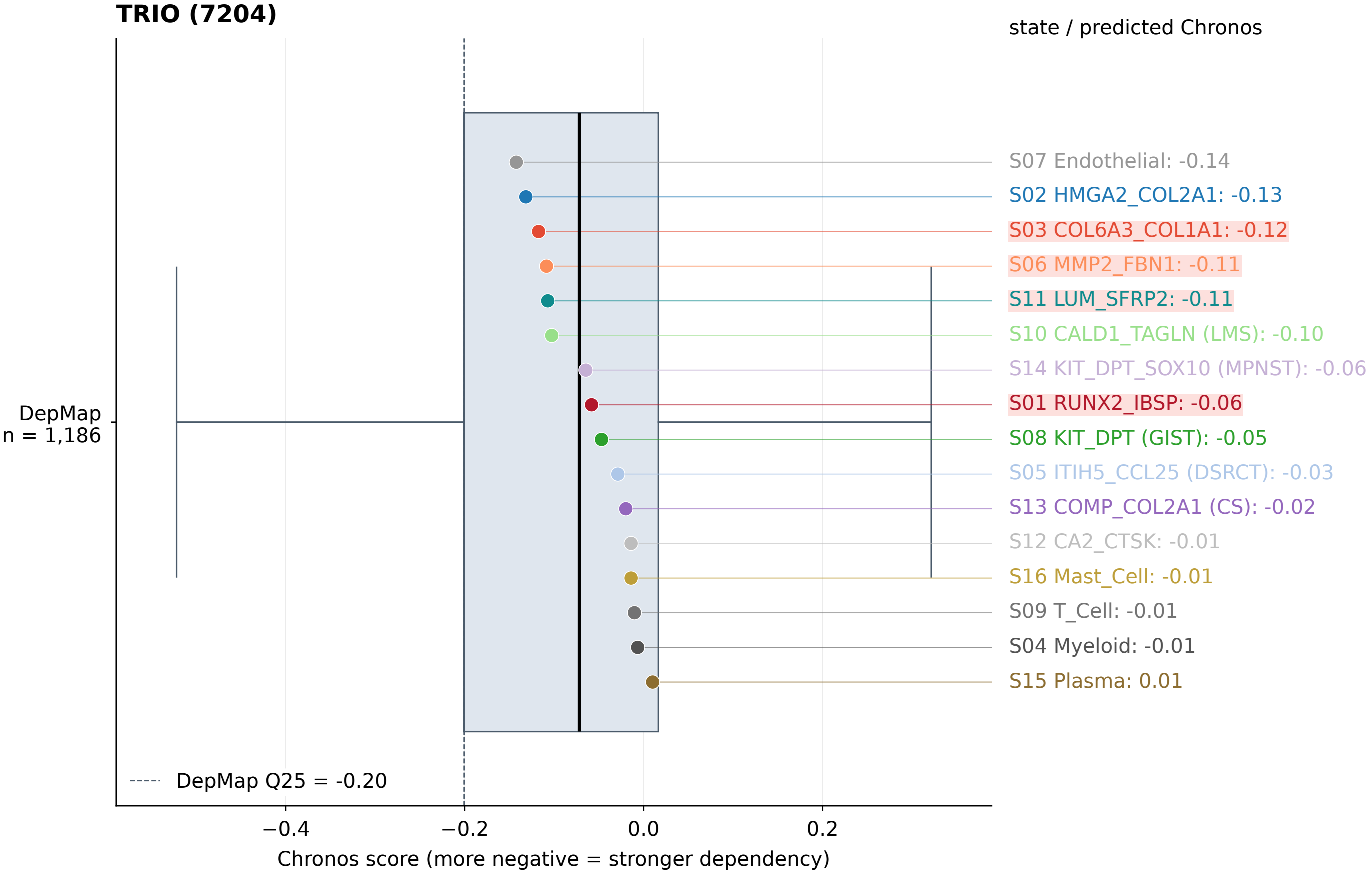

TRIO (7204)
state / predicted Chronos
S07 Endothelial: -0.14
S02 HMGA2_COL2A1: -0.13
S03 COL6A3_COL1A1: -0.12
S06 MMP2_FBN1: -0.11
S11 LUM_SFRP2: -0.11
S10 CALD1_TAGLN (LMS): -0.10
S14 KIT_DPT_SOX10 (MPNST): -0.06
S01 RUNX2_IBSP: -0.06
S08 KIT_DPT (GIST): -0.05
S05 ITIH5_CCL25 (DSRCT): -0.03
S13 COMP_COL2A1 (CS): -0.02
S12 CA2_CTSK: -0.01
S16 Mast_Cell: -0.01
S09 T_Cell: -0.01
S04 Myeloid: -0.01
S15 Plasma: 0.01
DepMap
n = 1,186
DepMap Q25 = -0.20
−0.4
−0.2
0.0
0.2
Chronos score (more negative = stronger dependency)

### TRNAU1AP (54952)

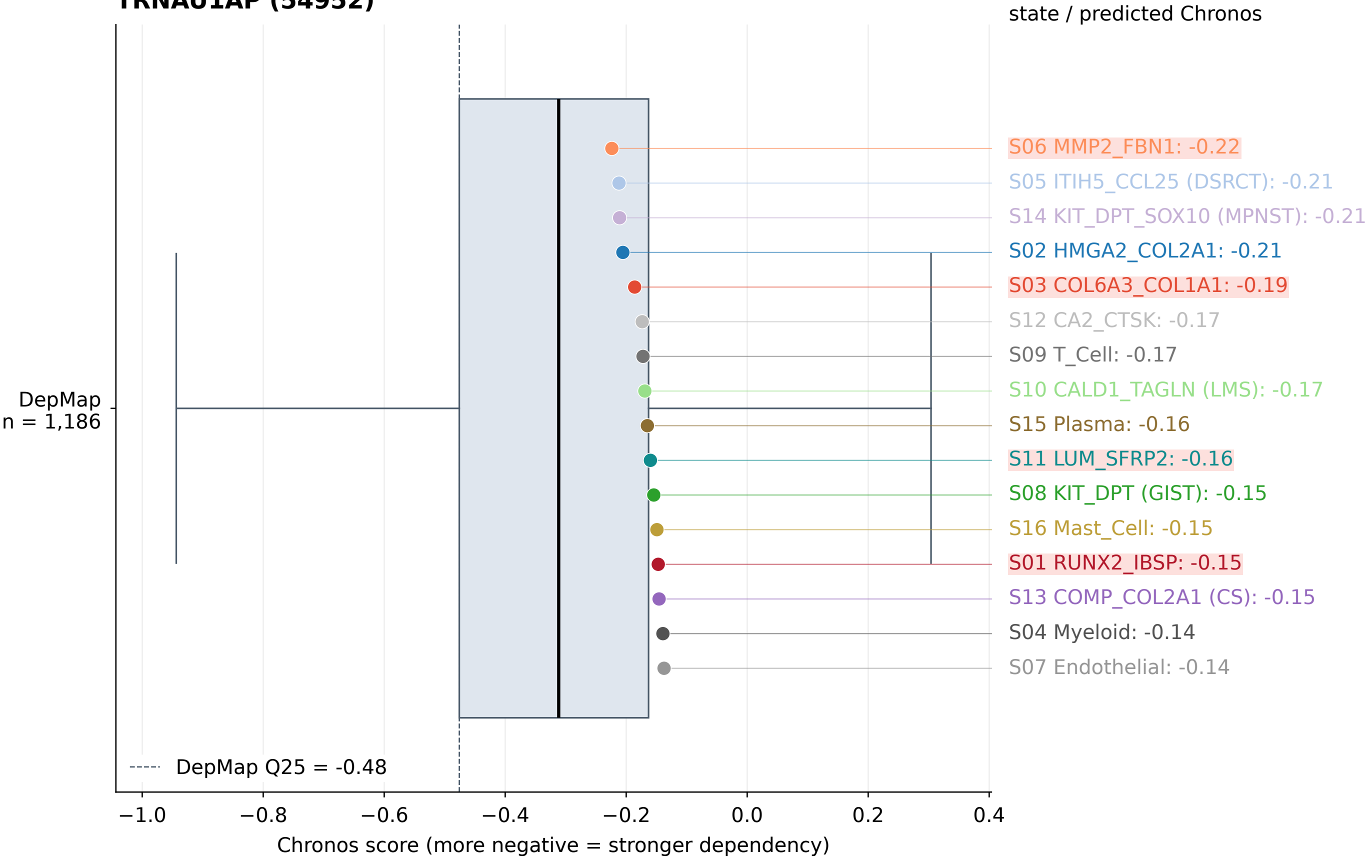

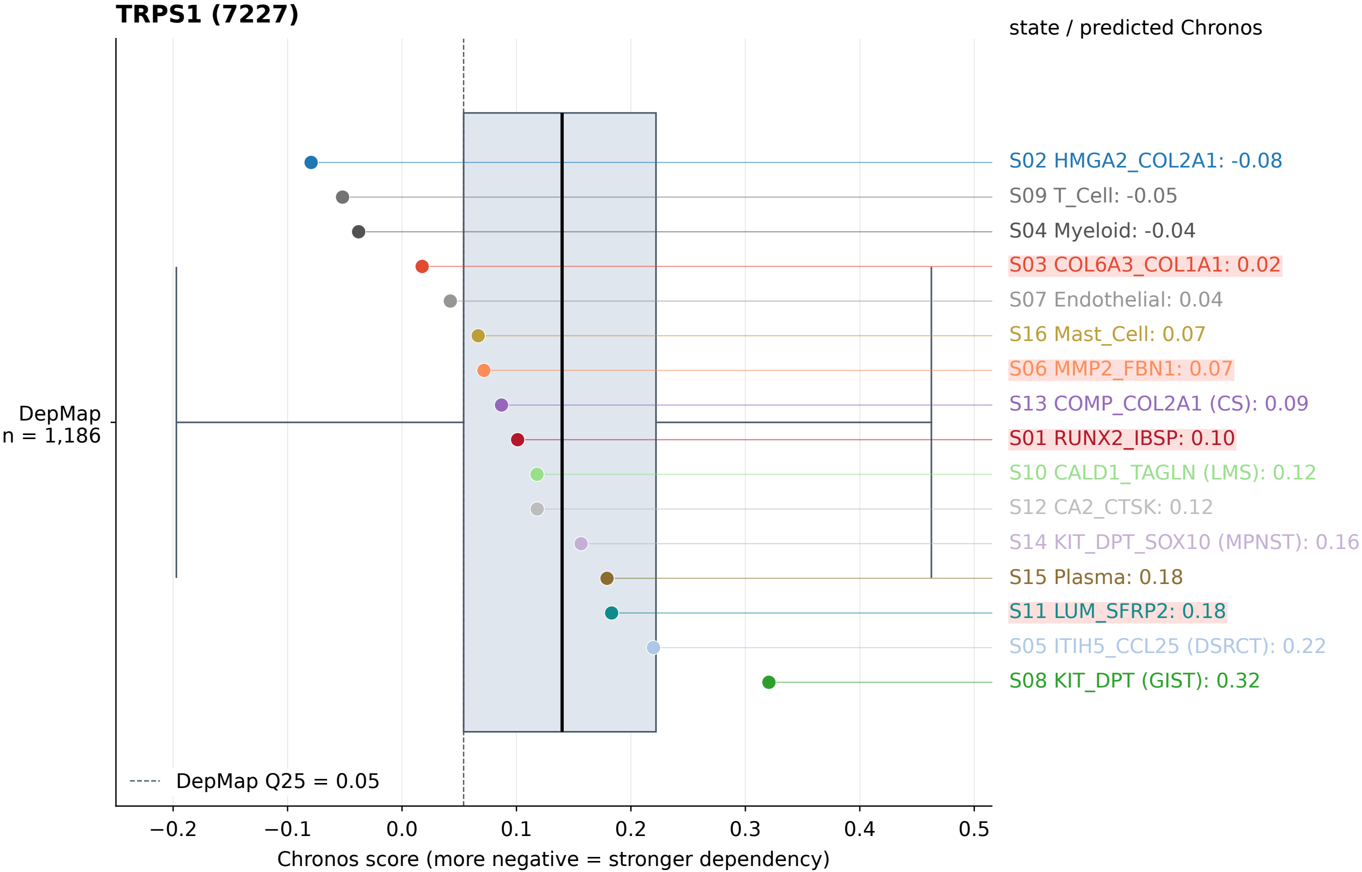

TRPS1 (7227)
state / predicted Chronos
S02 HMGA2_COL2A1: -0.08
S09 T_Cell: -0.05
S04 Myeloid: -0.04
S03 COL6A3_COL1A1: 0.02
S07 Endothelial: 0.04
S16 Mast_Cell: 0.07
S06 MMP2_FBN1: 0.07
S13 COMP_COL2A1 (CS): 0.09
S01 RUNX2_IBSP: 0.10
S10 CALD1_TAGLN (LMS): 0.12
S12 CA2_CTSK: 0.12
S14 KIT_DPT_SOX10 (MPNST): 0.16
S15 Plasma: 0.18
S11 LUM_SFRP2: 0.18
S05 ITIH5_CCL25 (DSRCT): 0.22
S08 KIT_DPT (GIST): 0.32
DepMap
n = 1,186
DepMap Q25 = 0.05
−0.2 −0.1 0.0 0.1 0.2 0.3 0.4 0.5
Chronos score (more negative = stronger dependency)

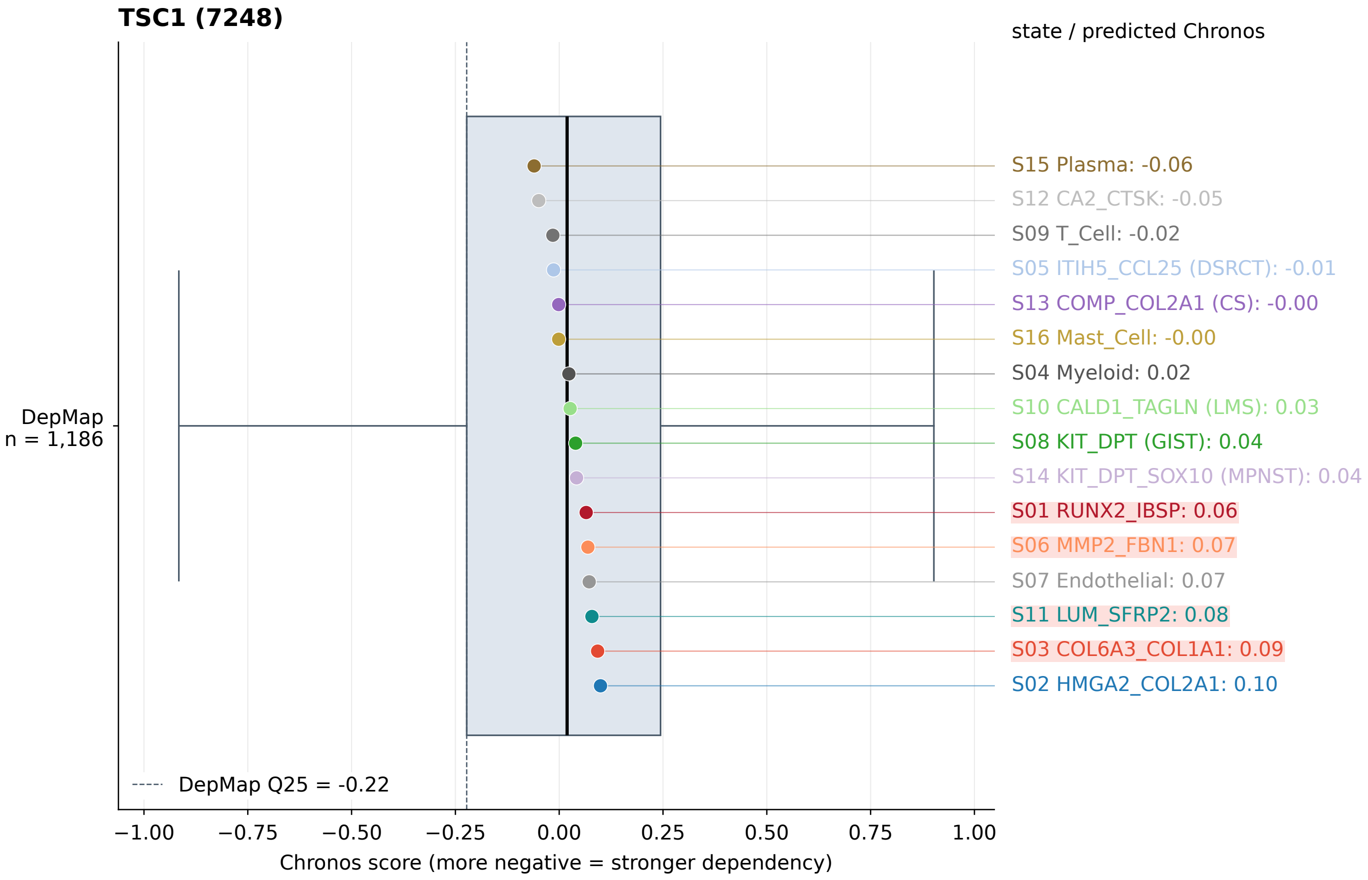

TSC1 (7248)
state / predicted Chronos
S15 Plasma: -0.06
S12 CA2_CTSK: -0.05
S09 T_Cell: -0.02
S05 ITIH5_CCL25 (DSRCT): -0.01
S13 COMP_COL2A1 (CS): -0.00
S16 Mast_Cell: -0.00
S04 Myeloid: 0.02
S10 CALD1_TAGLN (LMS): 0.03
S08 KIT_DPT (GIST): 0.04
S14 KIT_DPT_SOX10 (MPNST): 0.04
S01 RUNX2_IBSP: 0.06
S06 MMP2_FBN1: 0.07
S07 Endothelial: 0.07
S11 LUM_SFRP2: 0.08
S03 COL6A3_COL1A1: 0.09
S02 HMGA2_COL2A1: 0.10
DepMap
n = 1,186
DepMap Q25 = -0.22
−1.00 −0.75 −0.50 −0.25 0.00 0.25 0.50 0.75 1.00
Chronos score (more negative = stronger dependency)

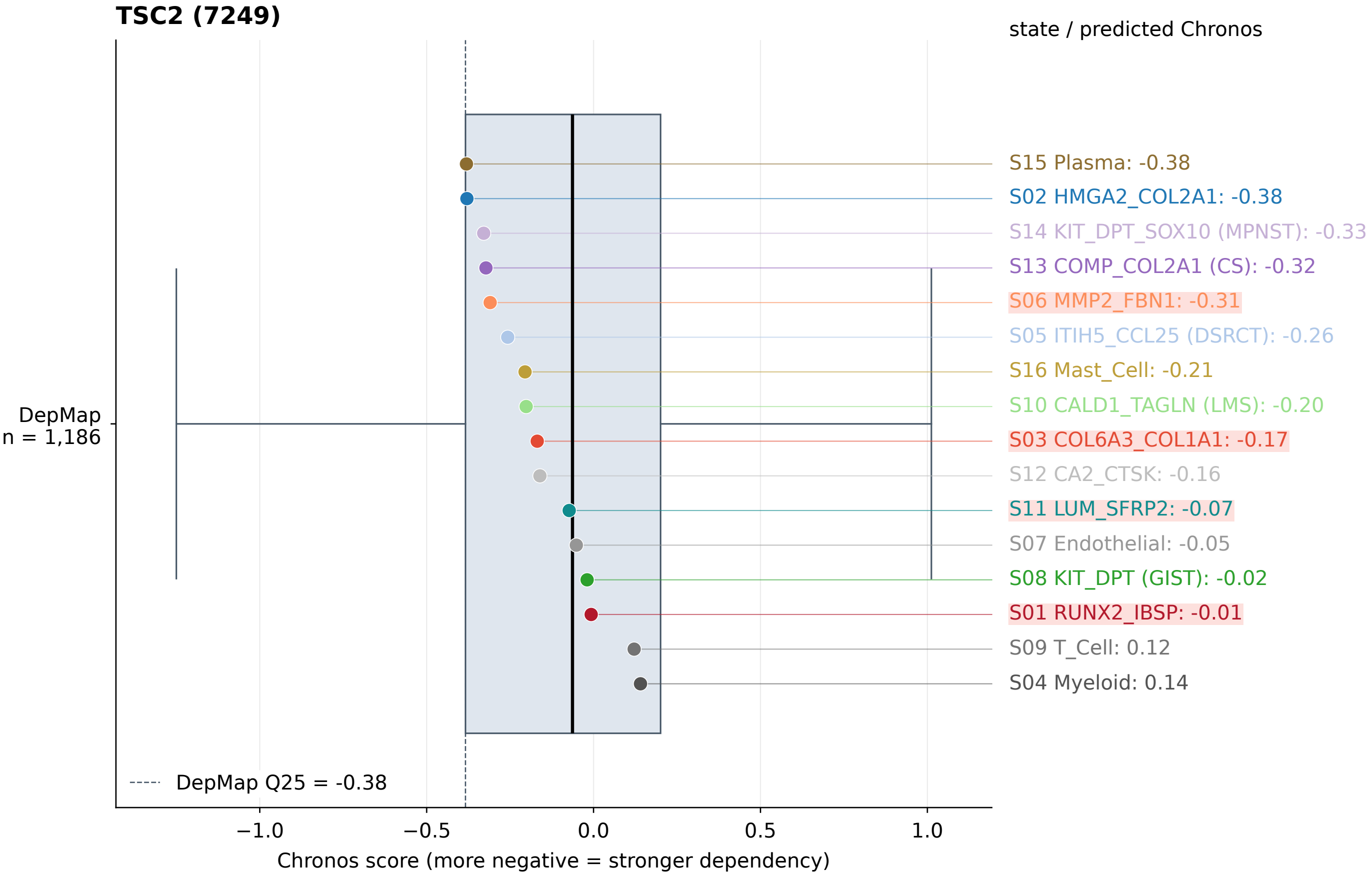

TSC2 (7249)
state / predicted Chronos
S15 Plasma: -0.38
S02 HMGA2_COL2A1: -0.38
S14 KIT_DPT_SOX10 (MPNST): -0.33
S13 COMP_COL2A1 (CS): -0.32
S06 MMP2_FBN1: -0.31
S05 ITIH5_CCL25 (DSRCT): -0.26
S16 Mast_Cell: -0.21
S10 CALD1_TAGLN (LMS): -0.20
S03 COL6A3_COL1A1: -0.17
S12 CA2_CTSK: -0.16
S11 LUM_SFRP2: -0.07
S07 Endothelial: -0.05
S08 KIT_DPT (GIST): -0.02
S01 RUNX2_IBSP: -0.01
S09 T_Cell: 0.12
S04 Myeloid: 0.14
DepMap
n = 1,186
DepMap Q25 = -0.38
−1.0
−0.5
0.0
0.5
1.0
Chronos score (more negative = stronger dependency)

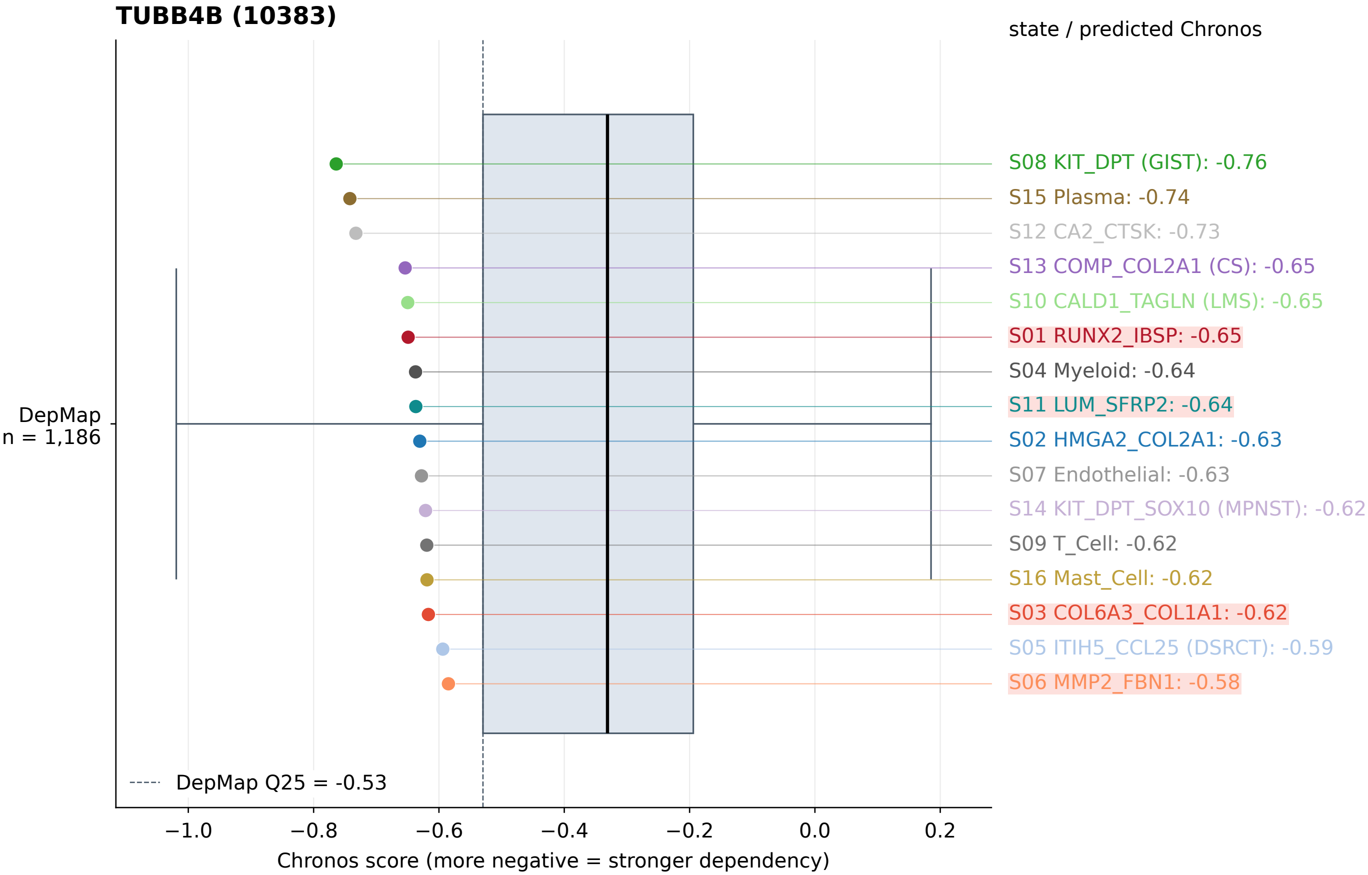

TUBB4B (10383)
state / predicted Chronos
S08 KIT_DPT (GIST): -0.76
S15 Plasma: -0.74
S12 CA2_CTSK: -0.73
S13 COMP_COL2A1 (CS): -0.65
S10 CALD1_TAGLN (LMS): -0.65
S01 RUNX2_IBSP: -0.65
S04 Myeloid: -0.64
S11 LUM_SFRP2: -0.64
S02 HMGA2_COL2A1: -0.63
S07 Endothelial: -0.63
S14 KIT_DPT_SOX10 (MPNST): -0.62
S09 T_Cell: -0.62
S16 Mast_Cell: -0.62
S03 COL6A3_COL1A1: -0.62
S05 ITIH5_CCL25 (DSRCT): -0.59
S06 MMP2_FBN1: -0.58
DepMap
n = 1,186
DepMap Q25 = -0.53
−1.0 −0.8 −0.6 −0.4 −0.2 0.0 0.2
Chronos score (more negative = stronger dependency)

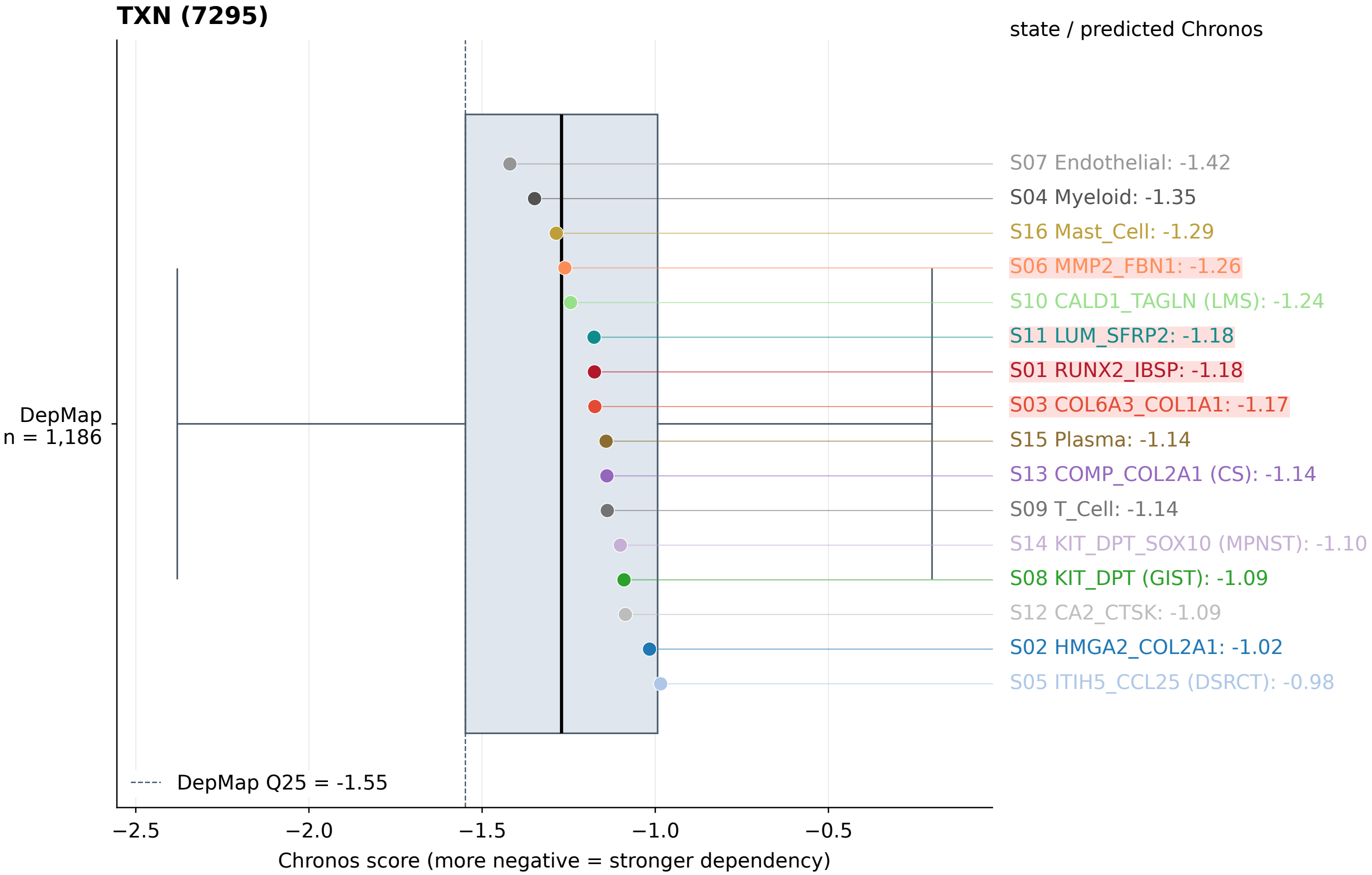

TXN (7295)
state / predicted Chronos
S07 Endothelial: -1.42
S04 Myeloid: -1.35
S16 Mast_Cell: -1.29
S06 MMP2_FBN1: -1.26
S10 CALD1_TAGLN (LMS): -1.24
S11 LUM_SFRP2: -1.18
S01 RUNX2_IBSP: -1.18
S03 COL6A3_COL1A1: -1.17
S15 Plasma: -1.14
S13 COMP_COL2A1 (CS): -1.14
S09 T_Cell: -1.14
S14 KIT_DPT_SOX10 (MPNST): -1.10
S08 KIT_DPT (GIST): -1.09
S12 CA2_CTSK: -1.09
S02 HMGA2_COL2A1: -1.02
S05 ITIH5_CCL25 (DSRCT): -0.98
DepMap
n = 1,186
DepMap Q25 = -1.55
−2.5
−2.0
−1.5
−1.0
−0.5
Chronos score (more negative = stronger dependency)

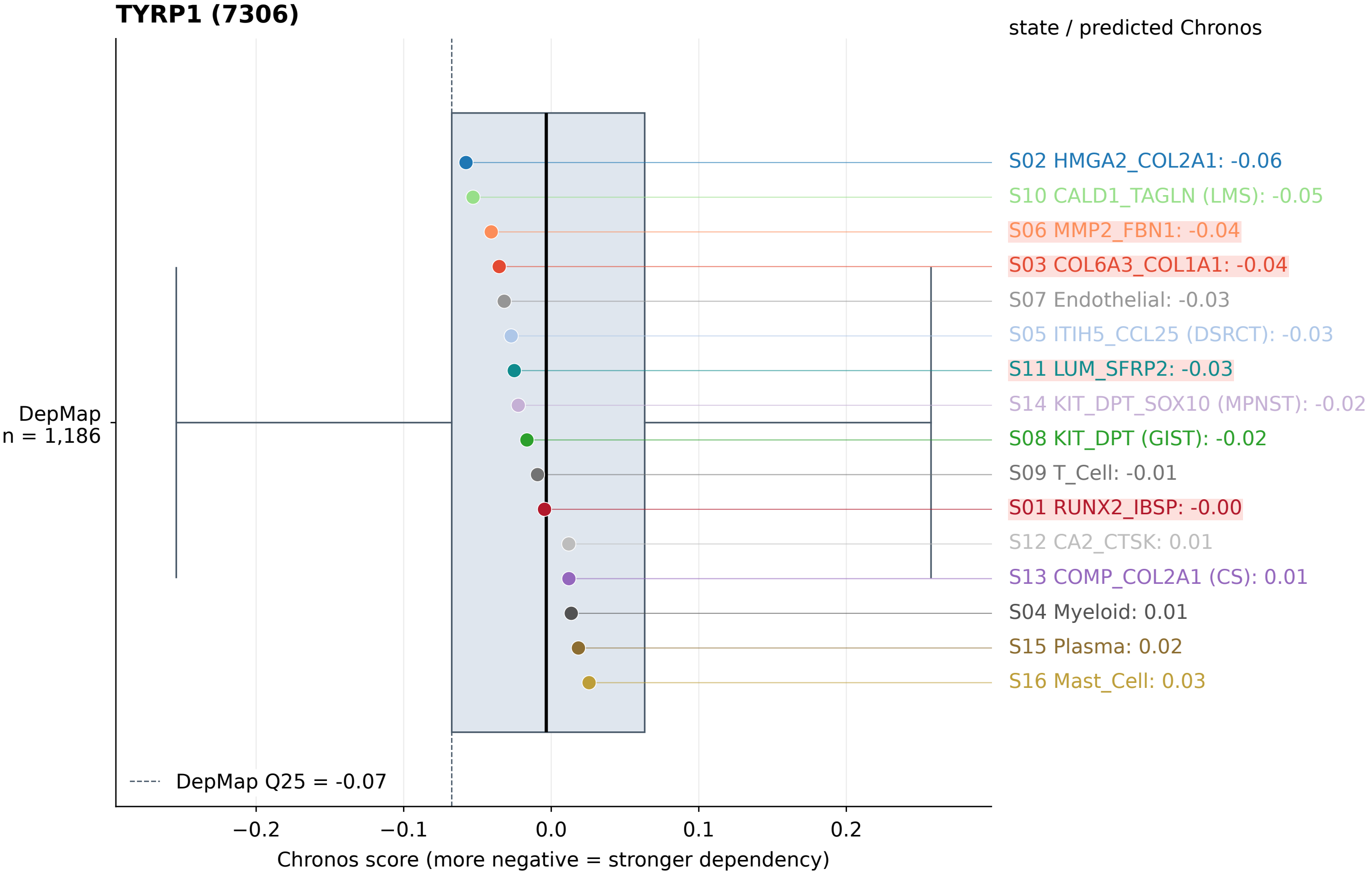

TYRP1 (7306)
state / predicted Chronos
S02 HMGA2_COL2A1: -0.06
S10 CALD1_TAGLN (LMS): -0.05
S06 MMP2_FBN1: -0.04
S03 COL6A3_COL1A1: -0.04
S07 Endothelial: -0.03
S05 ITIH5_CCL25 (DSRCT): -0.03
S11 LUM_SFRP2: -0.03
S14 KIT_DPT_SOX10 (MPNST): -0.02
S08 KIT_DPT (GIST): -0.02
S09 T_Cell: -0.01
S01 RUNX2_IBSP: -0.00
S12 CA2_CTSK: 0.01
S13 COMP_COL2A1 (CS): 0.01
S04 Myeloid: 0.01
S15 Plasma: 0.02
S16 Mast_Cell: 0.03
DepMap
n = 1,186
DepMap Q25 = -0.07
−0.2
−0.1
0.0
0.1
0.2
Chronos score (more negative = stronger dependency)

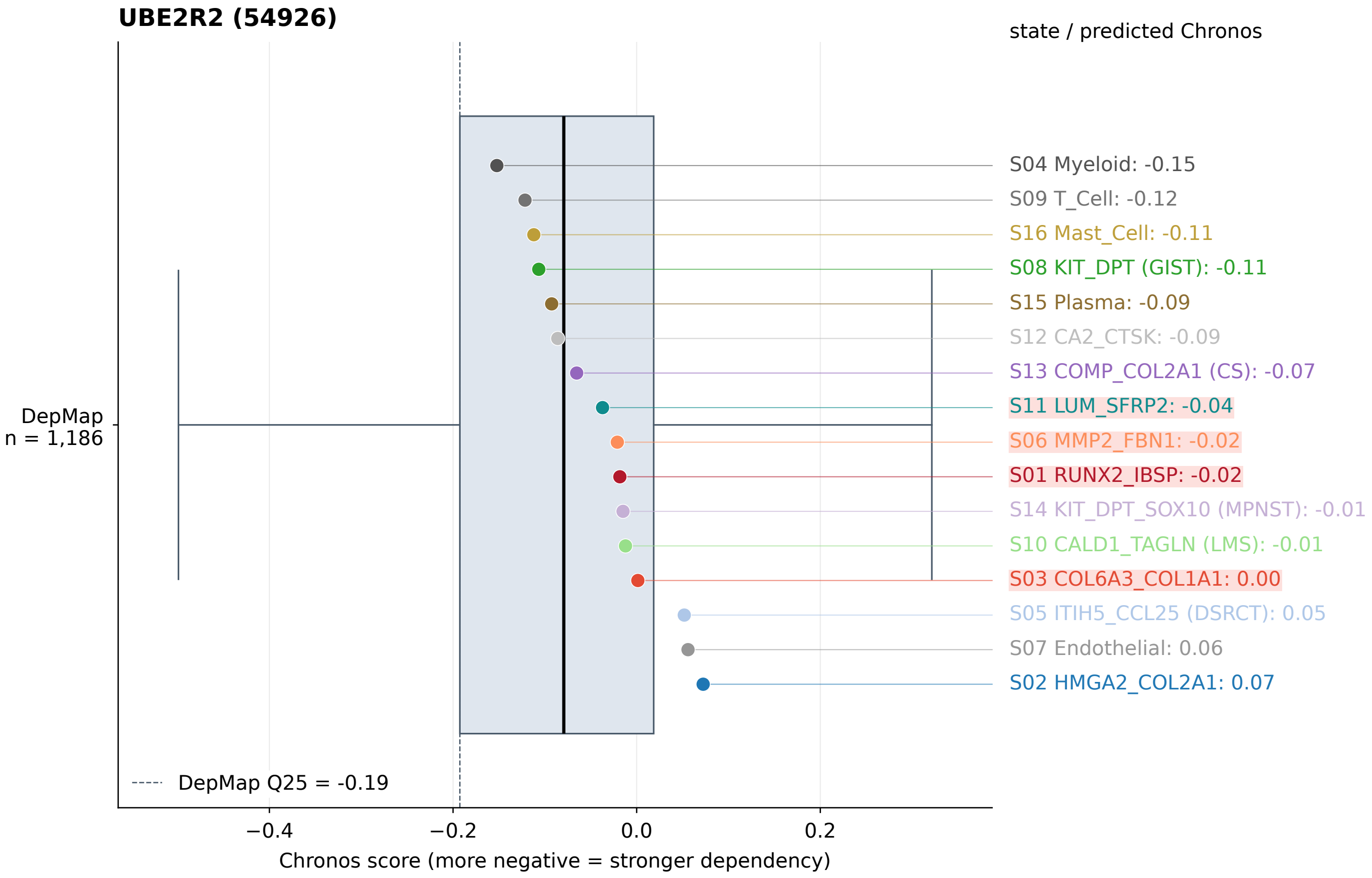

UBE2R2 (54926)
state / predicted Chronos
S04 Myeloid: -0.15
S09 T_Cell: -0.12
S16 Mast_Cell: -0.11
S08 KIT_DPT (GIST): -0.11
S15 Plasma: -0.09
S12 CA2_CTSK: -0.09
S13 COMP_COL2A1 (CS): -0.07
S11 LUM_SFRP2: -0.04
S06 MMP2_FBN1: -0.02
S01 RUNX2_IBSP: -0.02
S14 KIT_DPT_SOX10 (MPNST): -0.01
S10 CALD1_TAGLN (LMS): -0.01
S03 COL6A3_COL1A1: 0.00
S05 ITIH5_CCL25 (DSRCT): 0.05
S07 Endothelial: 0.06
S02 HMGA2_COL2A1: 0.07
DepMap
n = 1,186
DepMap Q25 = -0.19
−0.4
−0.2
0.0
0.2
Chronos score (more negative = stronger dependency)

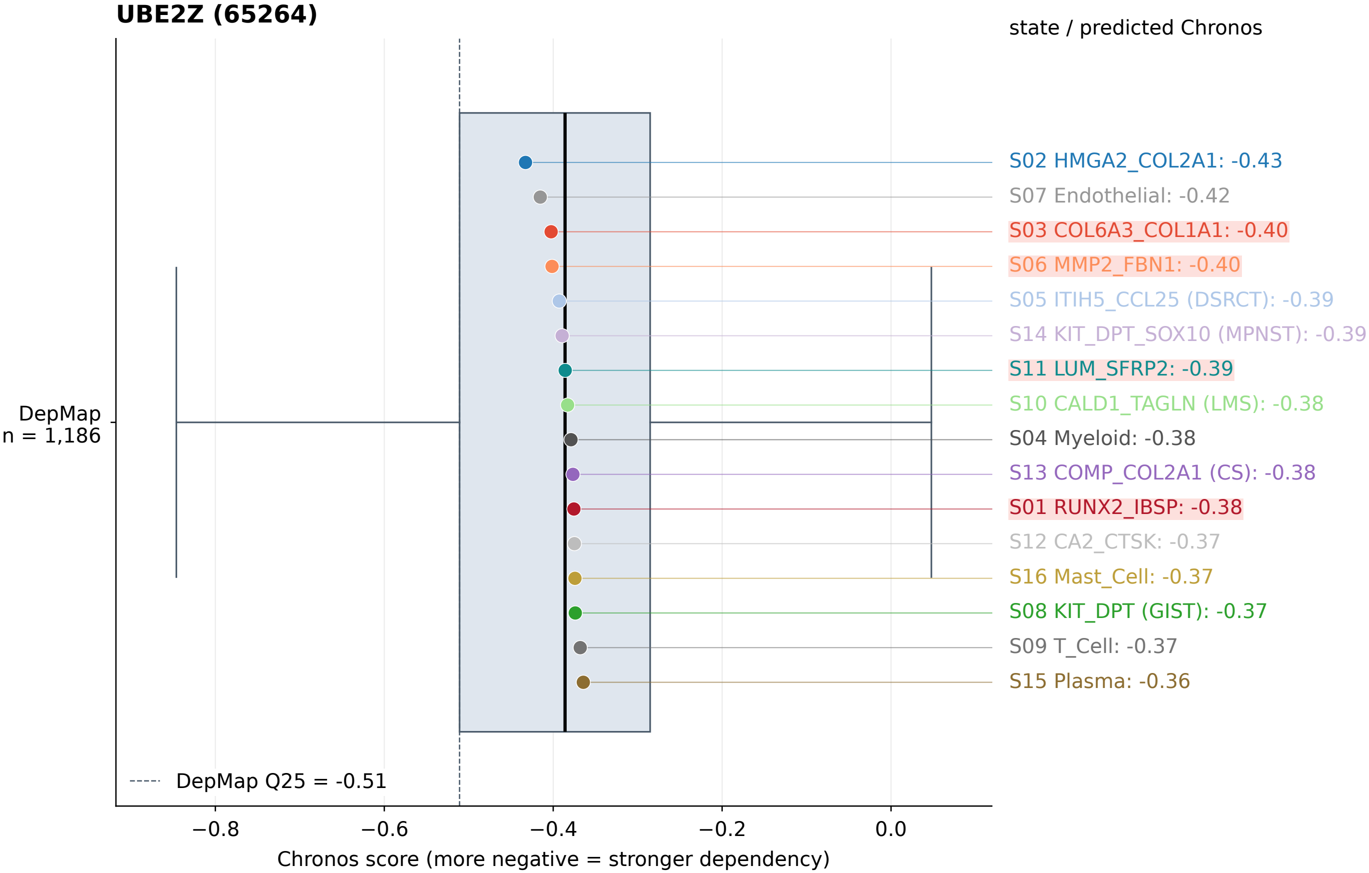

UBE2Z (65264)
state / predicted Chronos
S02 HMGA2_COL2A1: -0.43
S07 Endothelial: -0.42
S03 COL6A3_COL1A1: -0.40
S06 MMP2_FBN1: -0.40
S05 ITIH5_CCL25 (DSRCT): -0.39
S14 KIT_DPT_SOX10 (MPNST): -0.39
S11 LUM_SFRP2: -0.39
S10 CALD1_TAGLN (LMS): -0.38
S04 Myeloid: -0.38
S13 COMP_COL2A1 (CS): -0.38
S01 RUNX2_IBSP: -0.38
S12 CA2_CTSK: -0.37
S16 Mast_Cell: -0.37
S08 KIT_DPT (GIST): -0.37
S09 T_Cell: -0.37
S15 Plasma: -0.36
DepMap
n = 1,186
DepMap Q25 = -0.51
−0.8
−0.6
−0.4
−0.2
0.0
Chronos score (more negative = stronger dependency)

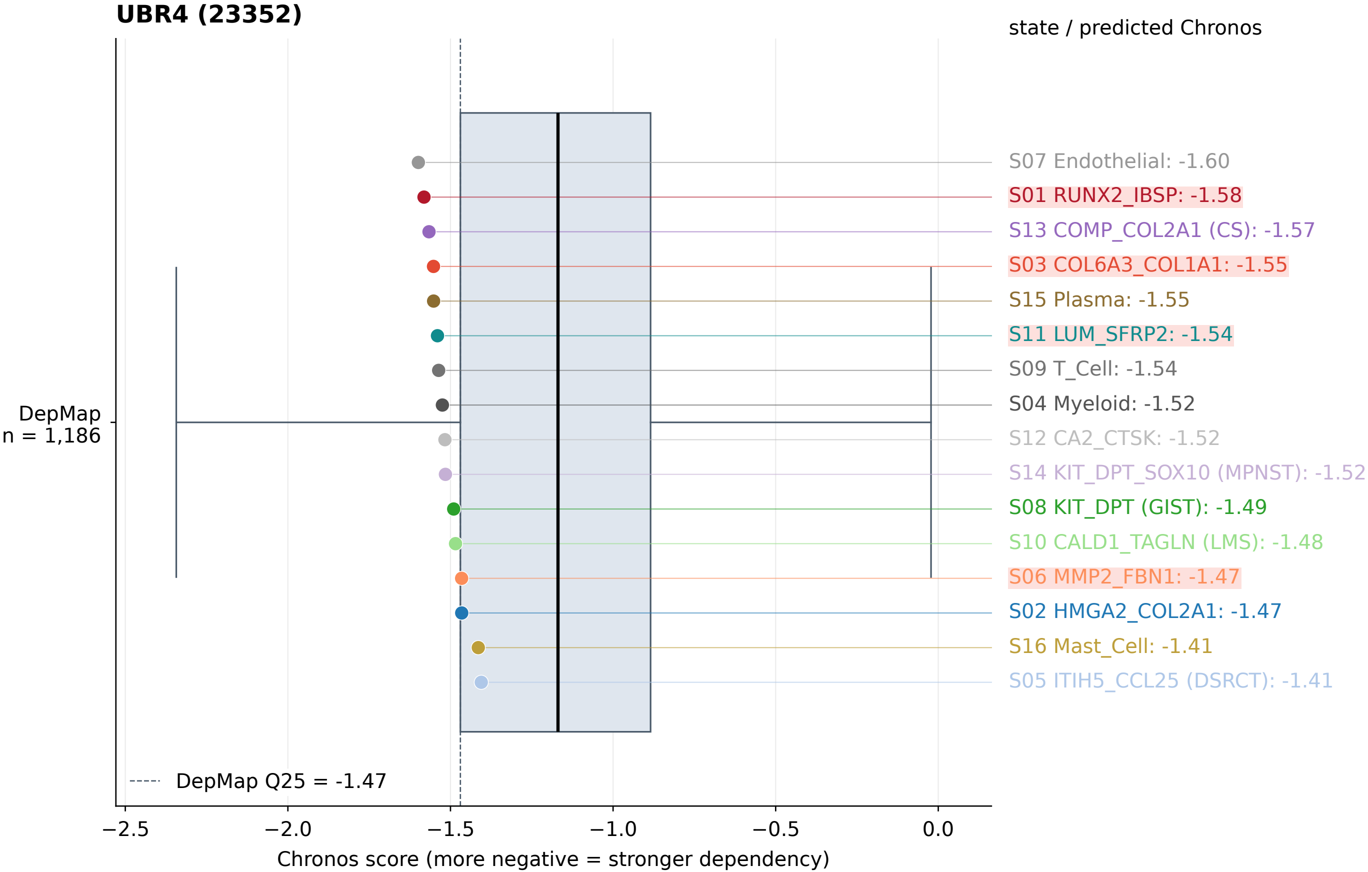

UBR4 (23352)
state / predicted Chronos
S07 Endothelial: -1.60
S01 RUNX2_IBSP: -1.58
S13 COMP_COL2A1 (CS): -1.57
S03 COL6A3_COL1A1: -1.55
S15 Plasma: -1.55
S11 LUM_SFRP2: -1.54
S09 T_Cell: -1.54
S04 Myeloid: -1.52
S12 CA2_CTSK: -1.52
S14 KIT_DPT_SOX10 (MPNST): -1.52
S08 KIT_DPT (GIST): -1.49
S10 CALD1_TAGLN (LMS): -1.48
S06 MMP2_FBN1: -1.47
S02 HMGA2_COL2A1: -1.47
S16 Mast_Cell: -1.41
S05 ITIH5_CCL25 (DSRCT): -1.41
DepMap
n = 1,186
DepMap Q25 = -1.47
−2.5
−2.0
−1.5
−1.0
−0.5
0.0
Chronos score (more negative = stronger dependency)

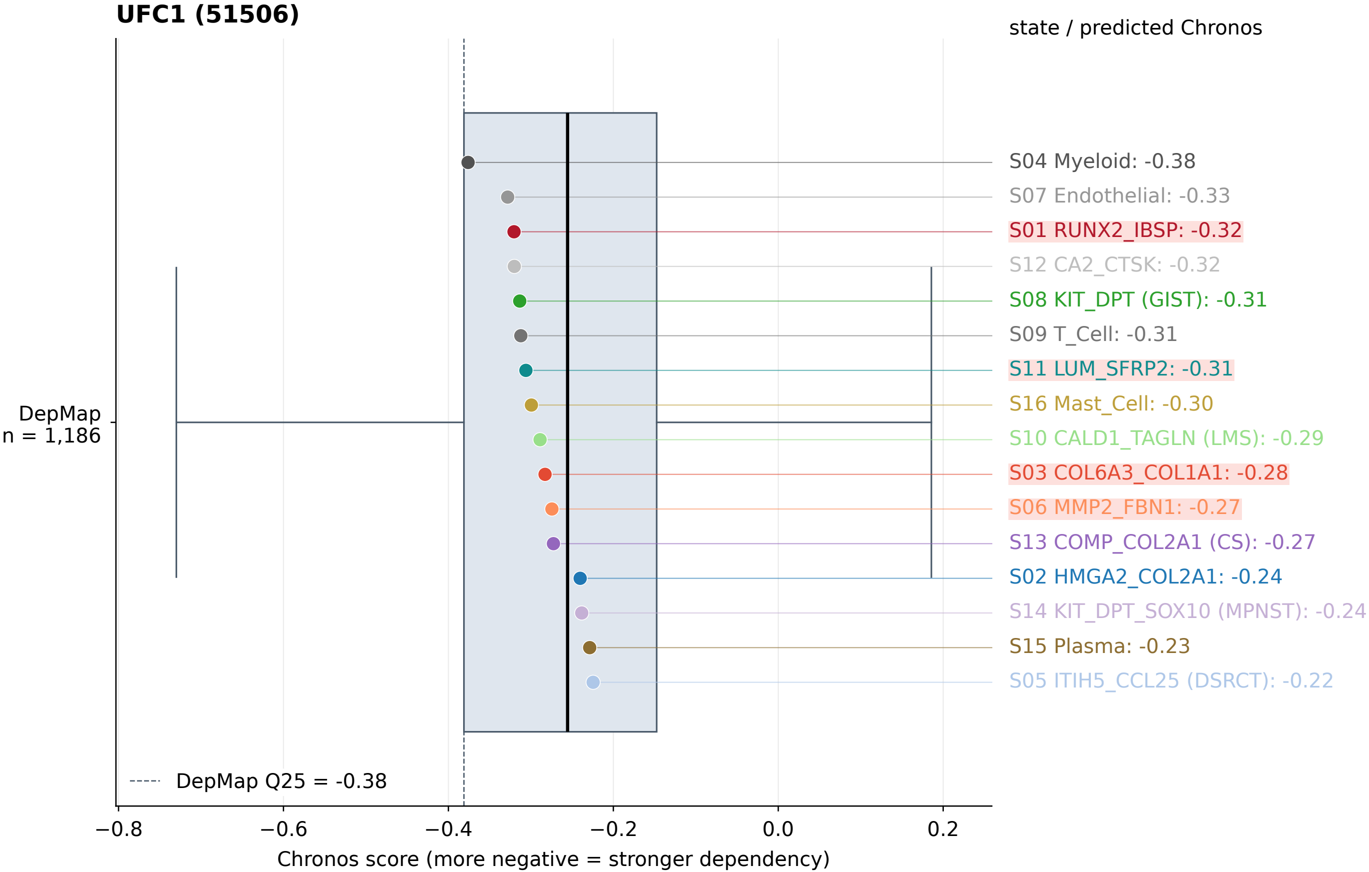

UFC1 (51506)
state / predicted Chronos
S04 Myeloid: -0.38
S07 Endothelial: -0.33
S01 RUNX2_IBSP: -0.32
S12 CA2_CTSK: -0.32
S08 KIT_DPT (GIST): -0.31
S09 T_Cell: -0.31
S11 LUM_SFRP2: -0.31
S16 Mast_Cell: -0.30
S10 CALD1_TAGLN (LMS): -0.29
S03 COL6A3_COL1A1: -0.28
S06 MMP2_FBN1: -0.27
S13 COMP_COL2A1 (CS): -0.27
S02 HMGA2_COL2A1: -0.24
S14 KIT_DPT_SOX10 (MPNST): -0.24
S15 Plasma: -0.23
S05 ITIH5_CCL25 (DSRCT): -0.22
DepMap
n = 1,186
DepMap Q25 = -0.38
−0.8 −0.6 −0.4 −0.2 0.0 0.2
Chronos score (more negative = stronger dependency)

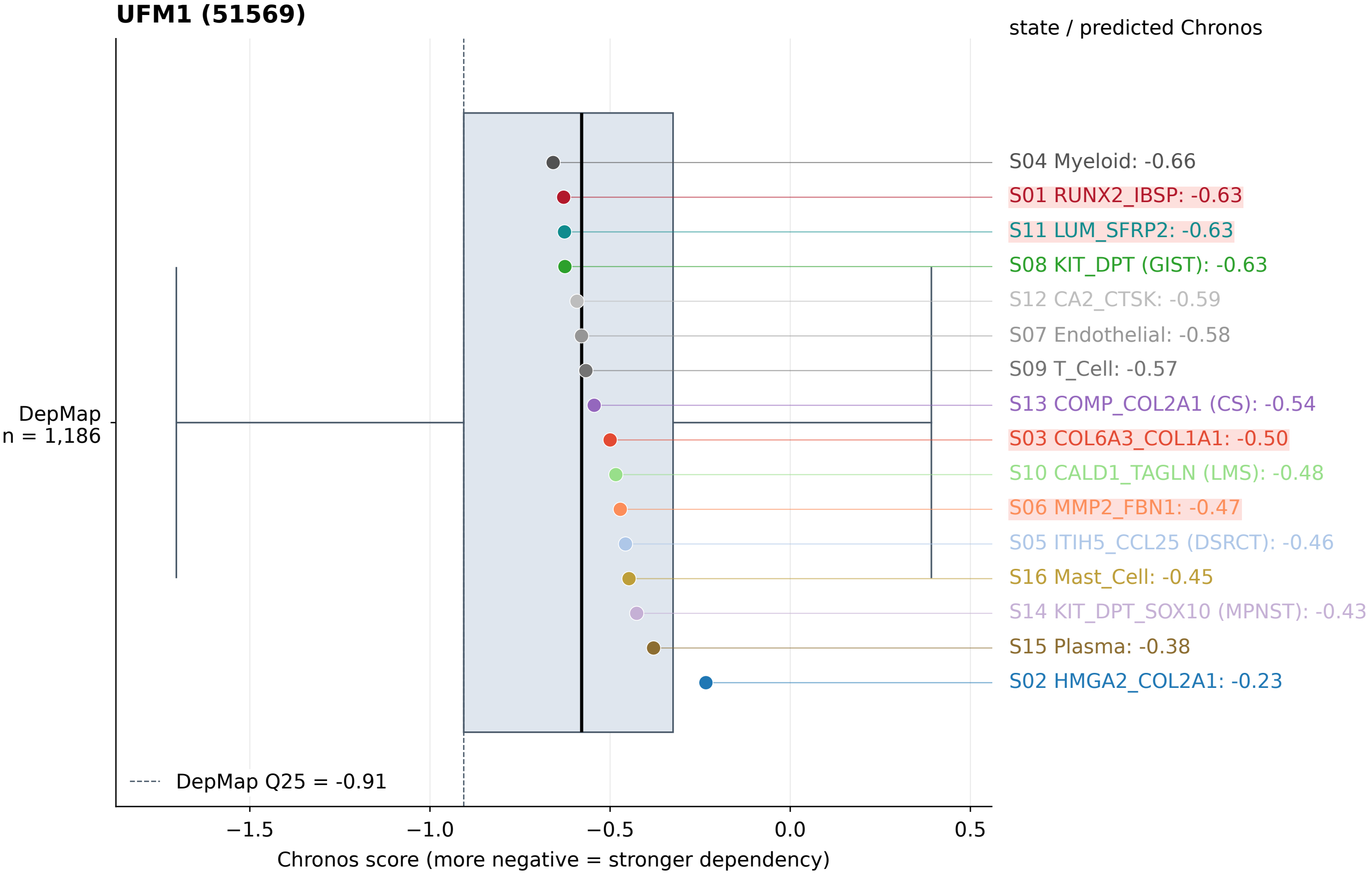

UFM1 (51569)
state / predicted Chronos
S04 Myeloid: -0.66
S01 RUNX2_IBSP: -0.63
S11 LUM_SFRP2: -0.63
S08 KIT_DPT (GIST): -0.63
S12 CA2_CTSK: -0.59
S07 Endothelial: -0.58
S09 T_Cell: -0.57
S13 COMP_COL2A1 (CS): -0.54
S03 COL6A3_COL1A1: -0.50
S10 CALD1_TAGLN (LMS): -0.48
S06 MMP2_FBN1: -0.47
S05 ITIH5_CCL25 (DSRCT): -0.46
S16 Mast_Cell: -0.45
S14 KIT_DPT_SOX10 (MPNST): -0.43
S15 Plasma: -0.38
S02 HMGA2_COL2A1: -0.23
DepMap
n = 1,186
DepMap Q25 = -0.91
−1.5
−1.0
−0.5
0.0
0.5
Chronos score (more negative = stronger dependency)

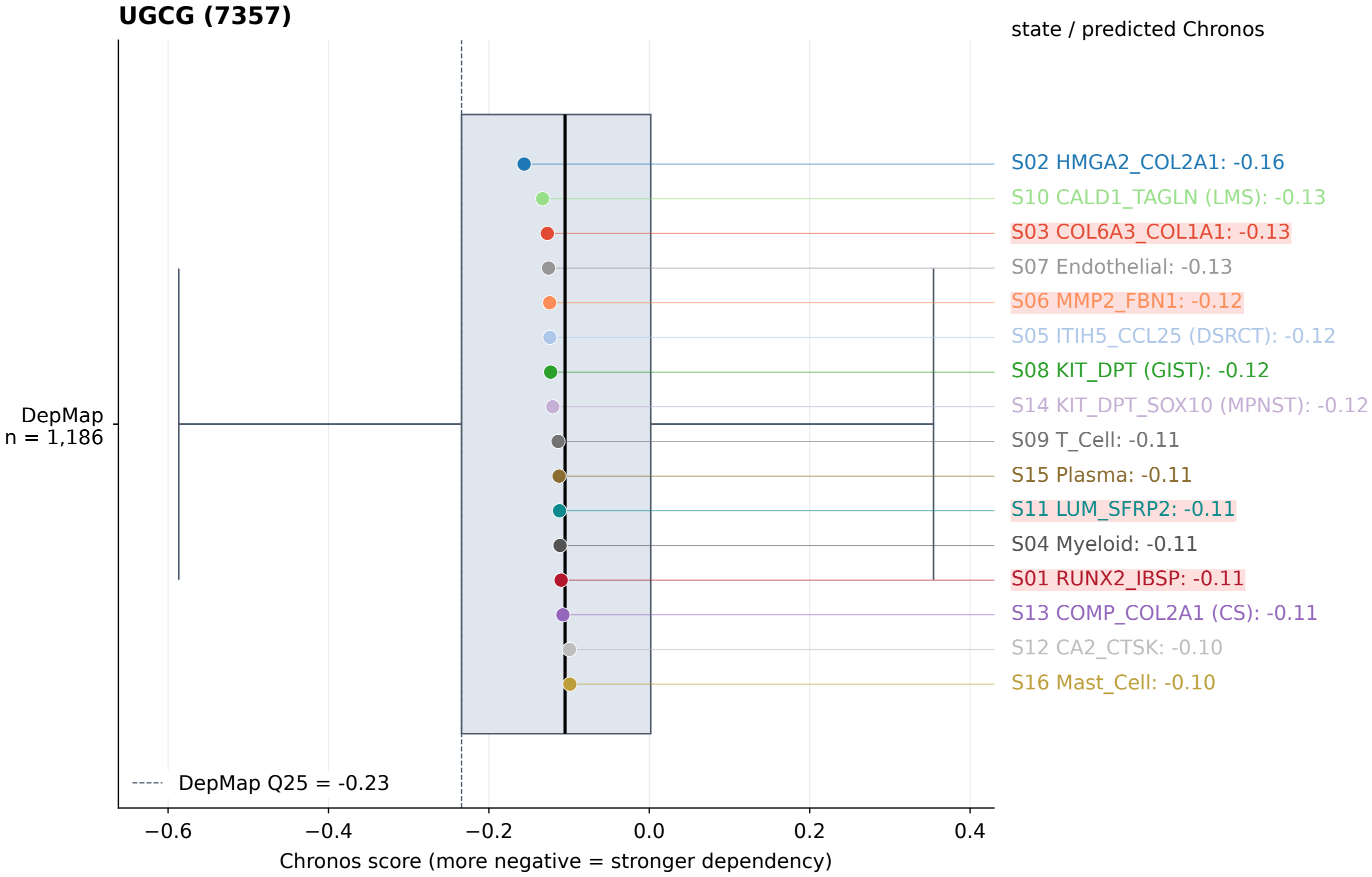

UGCG (7357)
state / predicted Chronos
S02 HMGA2_COL2A1: -0.16
S10 CALD1_TAGLN (LMS): -0.13
S03 COL6A3_COL1A1: -0.13
S07 Endothelial: -0.13
S06 MMP2_FBN1: -0.12
S05 ITIH5_CCL25 (DSRCT): -0.12
S08 KIT_DPT (GIST): -0.12
S14 KIT_DPT_SOX10 (MPNST): -0.12
S09 T_Cell: -0.11
S15 Plasma: -0.11
S11 LUM_SFRP2: -0.11
S04 Myeloid: -0.11
S01 RUNX2_IBSP: -0.11
S13 COMP_COL2A1 (CS): -0.11
S12 CA2_CTSK: -0.10
S16 Mast_Cell: -0.10
DepMap
n = 1,186
DepMap Q25 = -0.23
−0.6
−0.4
−0.2
0.0
0.2
0.4
Chronos score (more negative = stronger dependency)

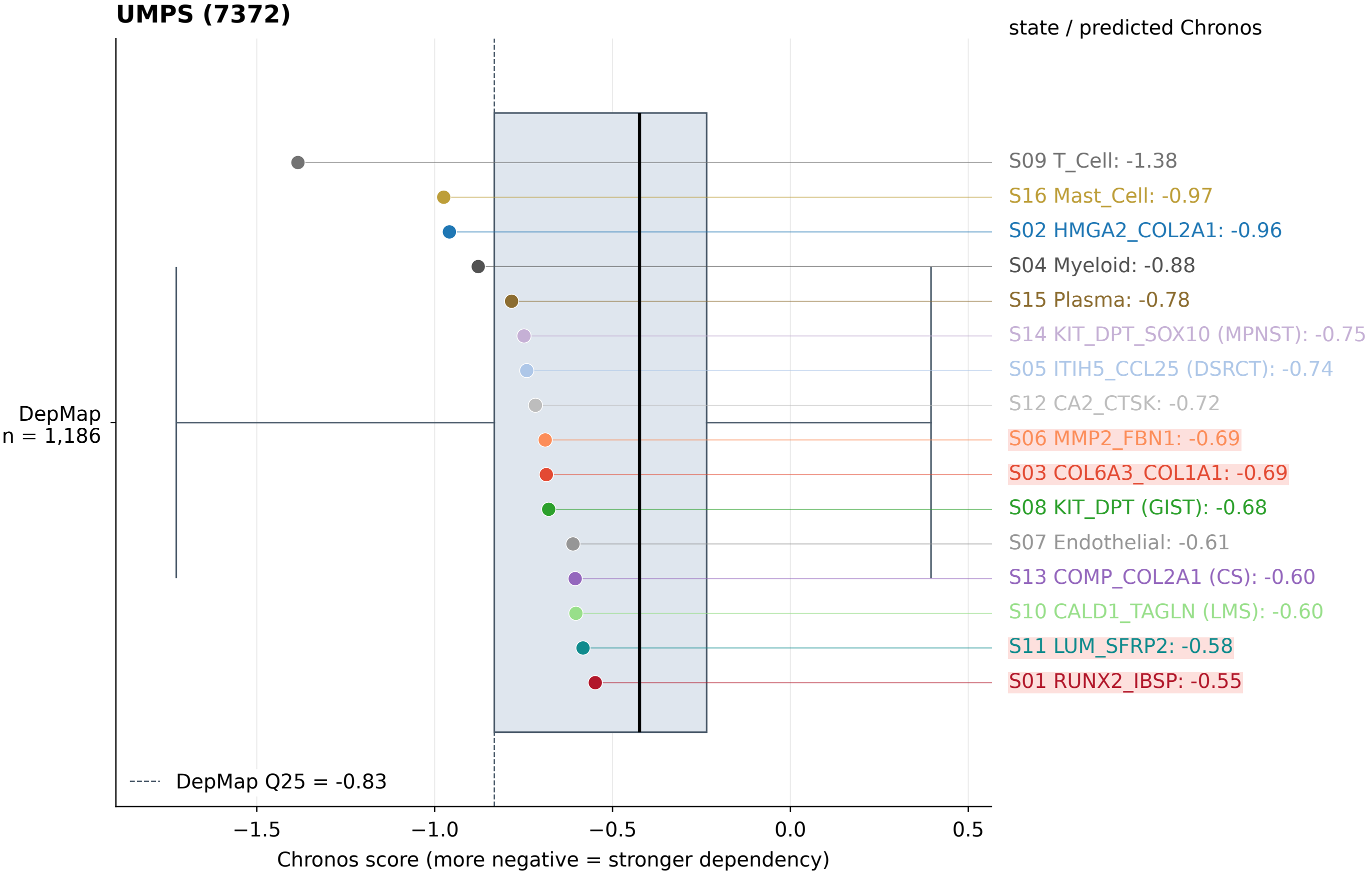

UMPS (7372)
state / predicted Chronos
S09 T_Cell: -1.38
S16 Mast_Cell: -0.97
S02 HMGA2_COL2A1: -0.96
S04 Myeloid: -0.88
S15 Plasma: -0.78
S14 KIT_DPT_SOX10 (MPNST): -0.75
S05 ITIH5_CCL25 (DSRCT): -0.74
S12 CA2_CTSK: -0.72
S06 MMP2_FBN1: -0.69
S03 COL6A3_COL1A1: -0.69
S08 KIT_DPT (GIST): -0.68
S07 Endothelial: -0.61
S13 COMP_COL2A1 (CS): -0.60
S10 CALD1_TAGLN (LMS): -0.60
S11 LUM_SFRP2: -0.58
S01 RUNX2_IBSP: -0.55
DepMap
n = 1,186
DepMap Q25 = -0.83
−1.5
−1.0
−0.5
0.0
0.5
Chronos score (more negative = stronger dependency)

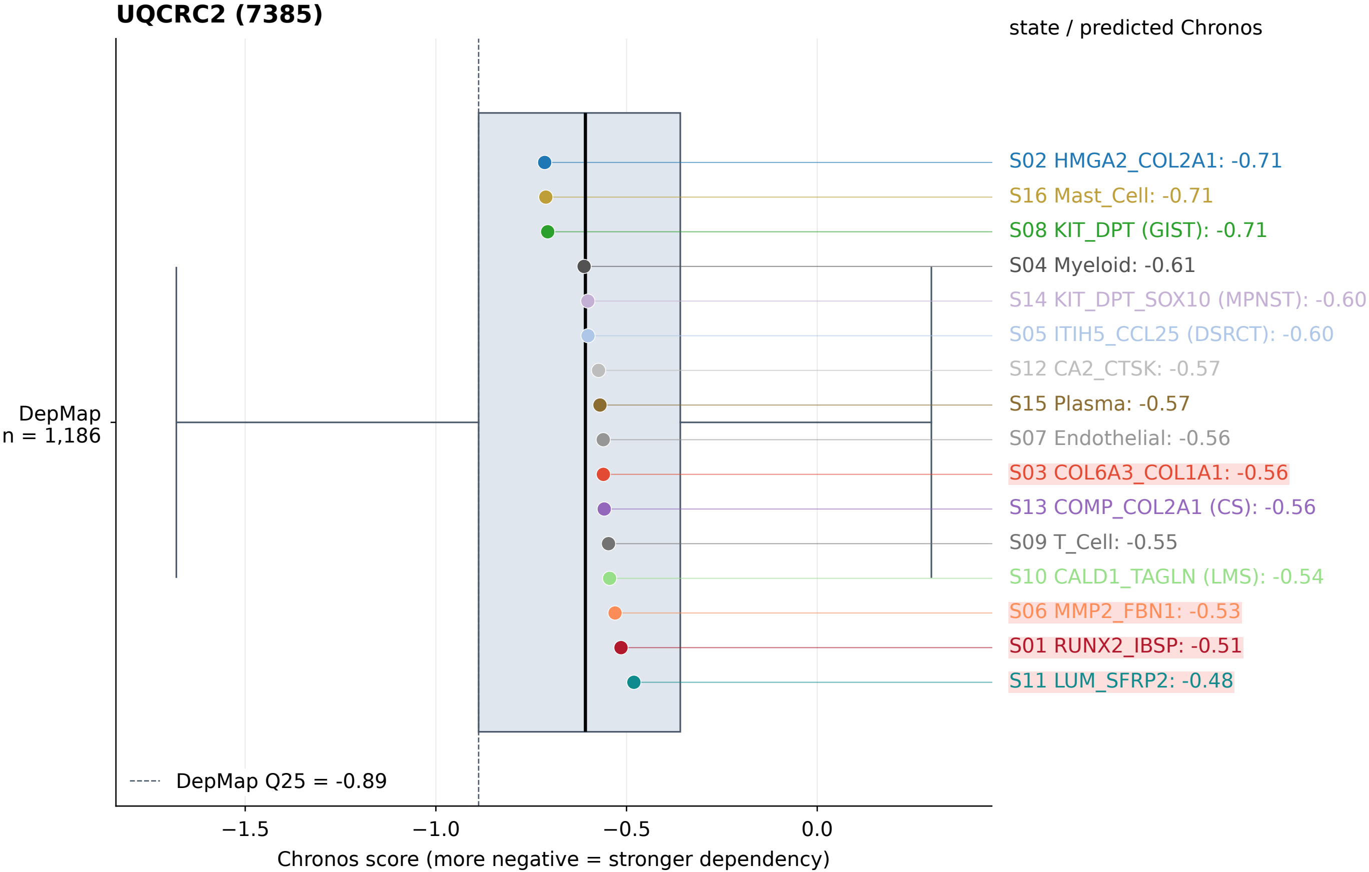

UQCRC2 (7385)
state / predicted Chronos
S02 HMGA2_COL2A1: -0.71
S16 Mast_Cell: -0.71
S08 KIT_DPT (GIST): -0.71
S04 Myeloid: -0.61
S14 KIT_DPT_SOX10 (MPNST): -0.60
S05 ITIH5_CCL25 (DSRCT): -0.60
S12 CA2_CTSK: -0.57
S15 Plasma: -0.57
S07 Endothelial: -0.56
S03 COL6A3_COL1A1: -0.56
S13 COMP_COL2A1 (CS): -0.56
S09 T_Cell: -0.55
S10 CALD1_TAGLN (LMS): -0.54
S06 MMP2_FBN1: -0.53
S01 RUNX2_IBSP: -0.51
S11 LUM_SFRP2: -0.48
DepMap
n = 1,186
DepMap Q25 = -0.89
−1.5
−1.0
−0.5
0.0
Chronos score (more negative = stronger dependency)

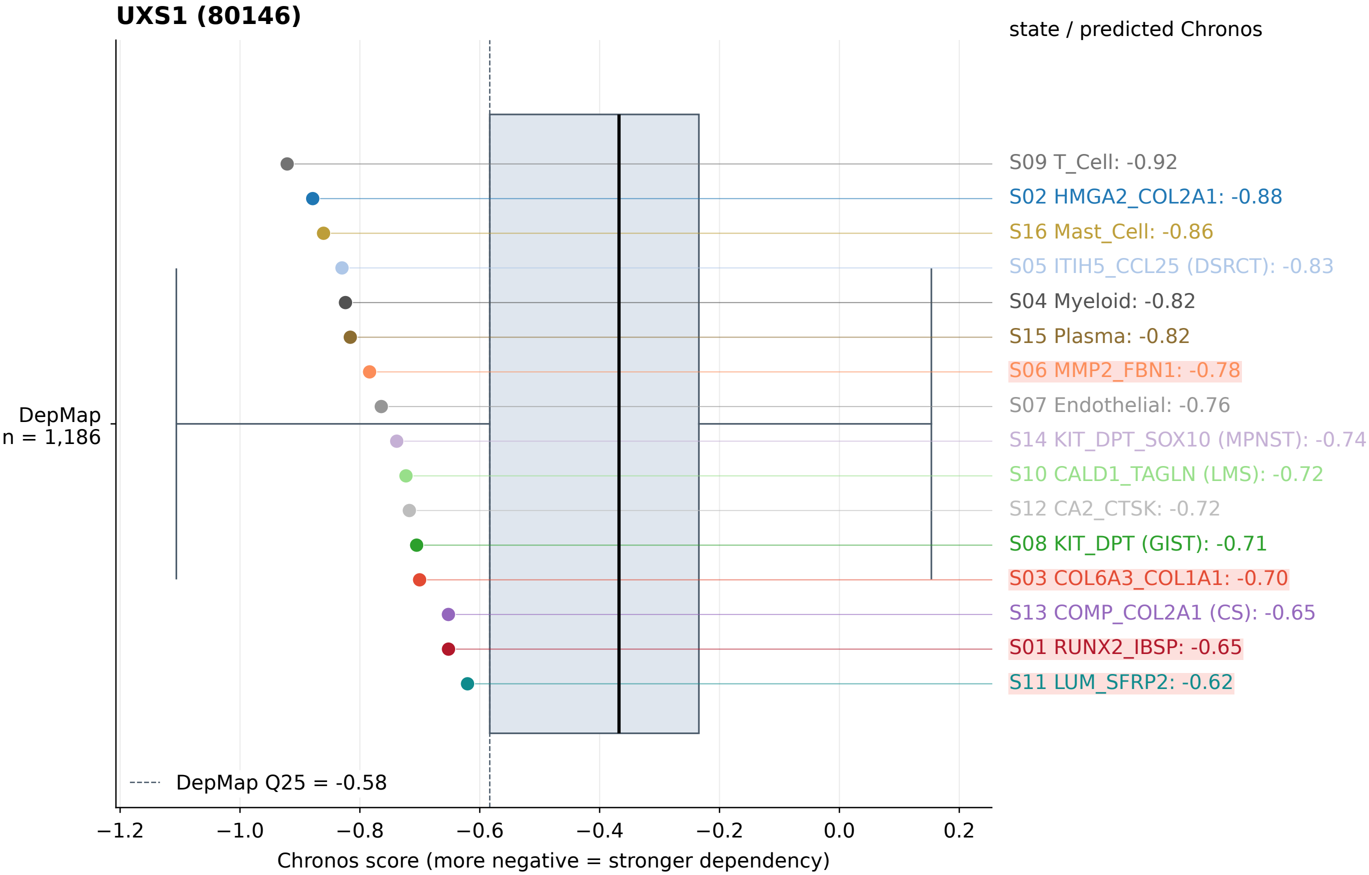

UXS1 (80146)
state / predicted Chronos
S09 T_Cell: -0.92
S02 HMGA2_COL2A1: -0.88
S16 Mast_Cell: -0.86
S05 ITIH5_CCL25 (DSRCT): -0.83
S04 Myeloid: -0.82
S15 Plasma: -0.82
S06 MMP2_FBN1: -0.78
S07 Endothelial: -0.76
S14 KIT_DPT_SOX10 (MPNST): -0.74
S10 CALD1_TAGLN (LMS): -0.72
S12 CA2_CTSK: -0.72
S08 KIT_DPT (GIST): -0.71
S03 COL6A3_COL1A1: -0.70
S13 COMP_COL2A1 (CS): -0.65
S01 RUNX2_IBSP: -0.65
S11 LUM_SFRP2: -0.62
DepMap
n = 1,186
DepMap Q25 = -0.58
−1.2 −1.0 −0.8 −0.6 −0.4 −0.2 0.0 0.2
Chronos score (more negative = stronger dependency)

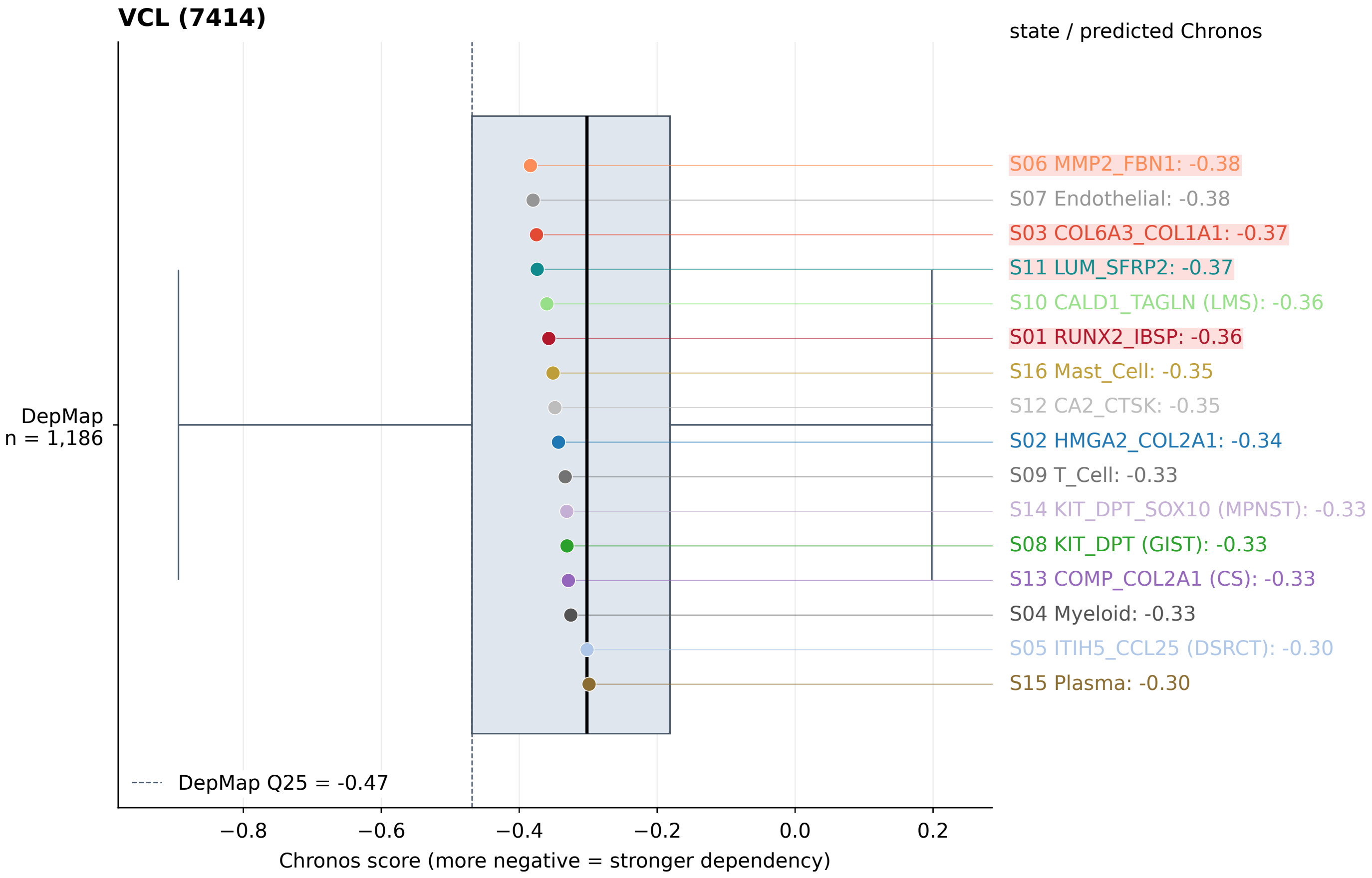

VCL (7414)
state / predicted Chronos
S06 MMP2_FBN1: -0.38
S07 Endothelial: -0.38
S03 COL6A3_COL1A1: -0.37
S11 LUM_SFRP2: -0.37
S10 CALD1_TAGLN (LMS): -0.36
S01 RUNX2_IBSP: -0.36
S16 Mast_Cell: -0.35
S12 CA2_CTSK: -0.35
S02 HMGA2_COL2A1: -0.34
S09 T_Cell: -0.33
S14 KIT_DPT_SOX10 (MPNST): -0.33
S08 KIT_DPT (GIST): -0.33
S13 COMP_COL2A1 (CS): -0.33
S04 Myeloid: -0.33
S05 ITIH5_CCL25 (DSRCT): -0.30
S15 Plasma: -0.30
DepMap
n = 1,186
DepMap Q25 = -0.47
−0.8
−0.6
−0.4
−0.2
0.0
0.2
Chronos score (more negative = stronger dependency)

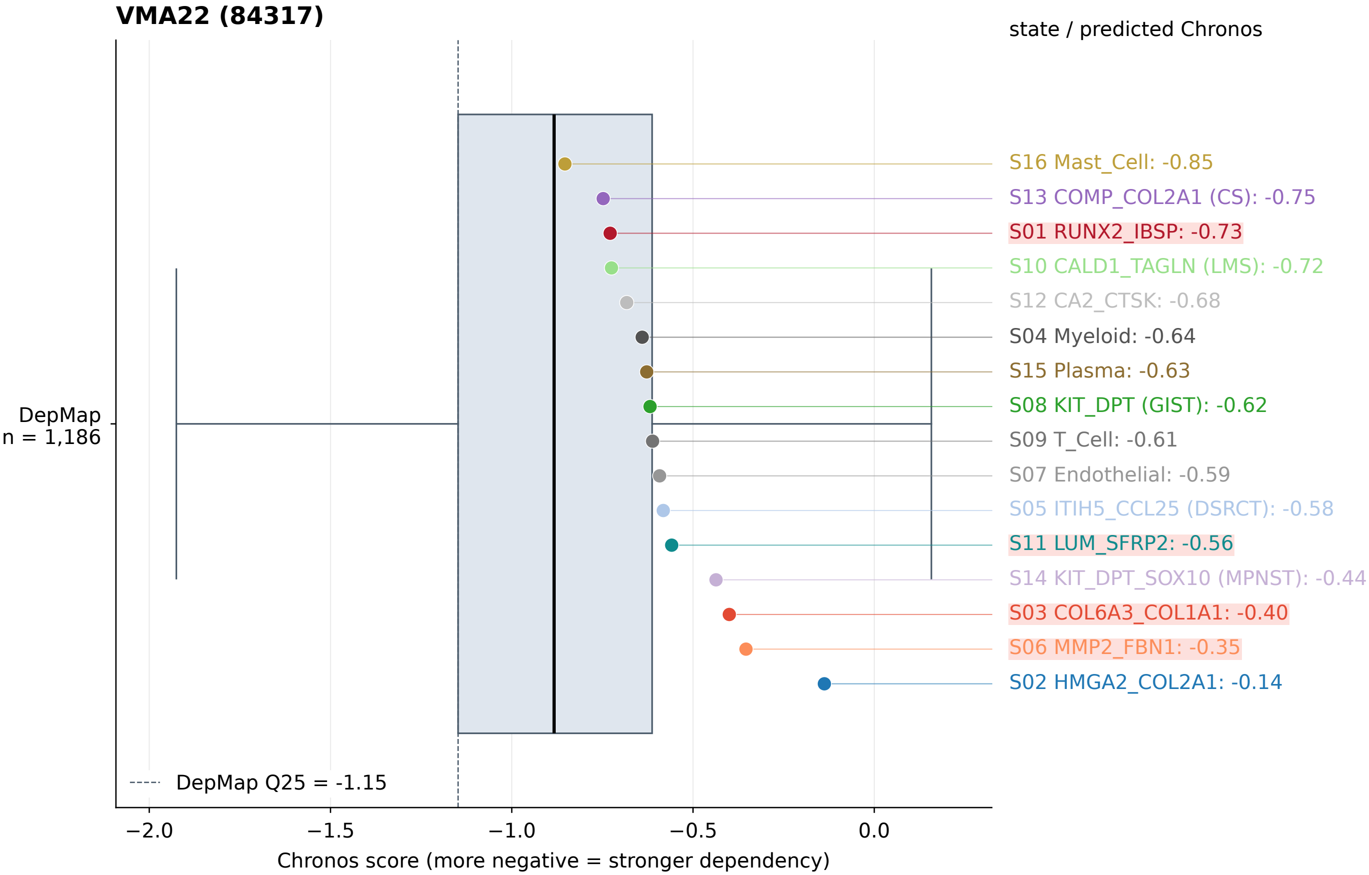

VMA22 (84317)
state / predicted Chronos
S16 Mast_Cell: -0.85
S13 COMP_COL2A1 (CS): -0.75
S01 RUNX2_IBSP: -0.73
S10 CALD1_TAGLN (LMS): -0.72
S12 CA2_CTSK: -0.68
S04 Myeloid: -0.64
S15 Plasma: -0.63
S08 KIT_DPT (GIST): -0.62
S09 T_Cell: -0.61
S07 Endothelial: -0.59
S05 ITIH5_CCL25 (DSRCT): -0.58
S11 LUM_SFRP2: -0.56
S14 KIT_DPT_SOX10 (MPNST): -0.44
S03 COL6A3_COL1A1: -0.40
S06 MMP2_FBN1: -0.35
S02 HMGA2_COL2A1: -0.14
DepMap
n = 1,186
DepMap Q25 = -1.15
−2.0
−1.5
−1.0
−0.5
0.0
Chronos score (more negative = stronger dependency)

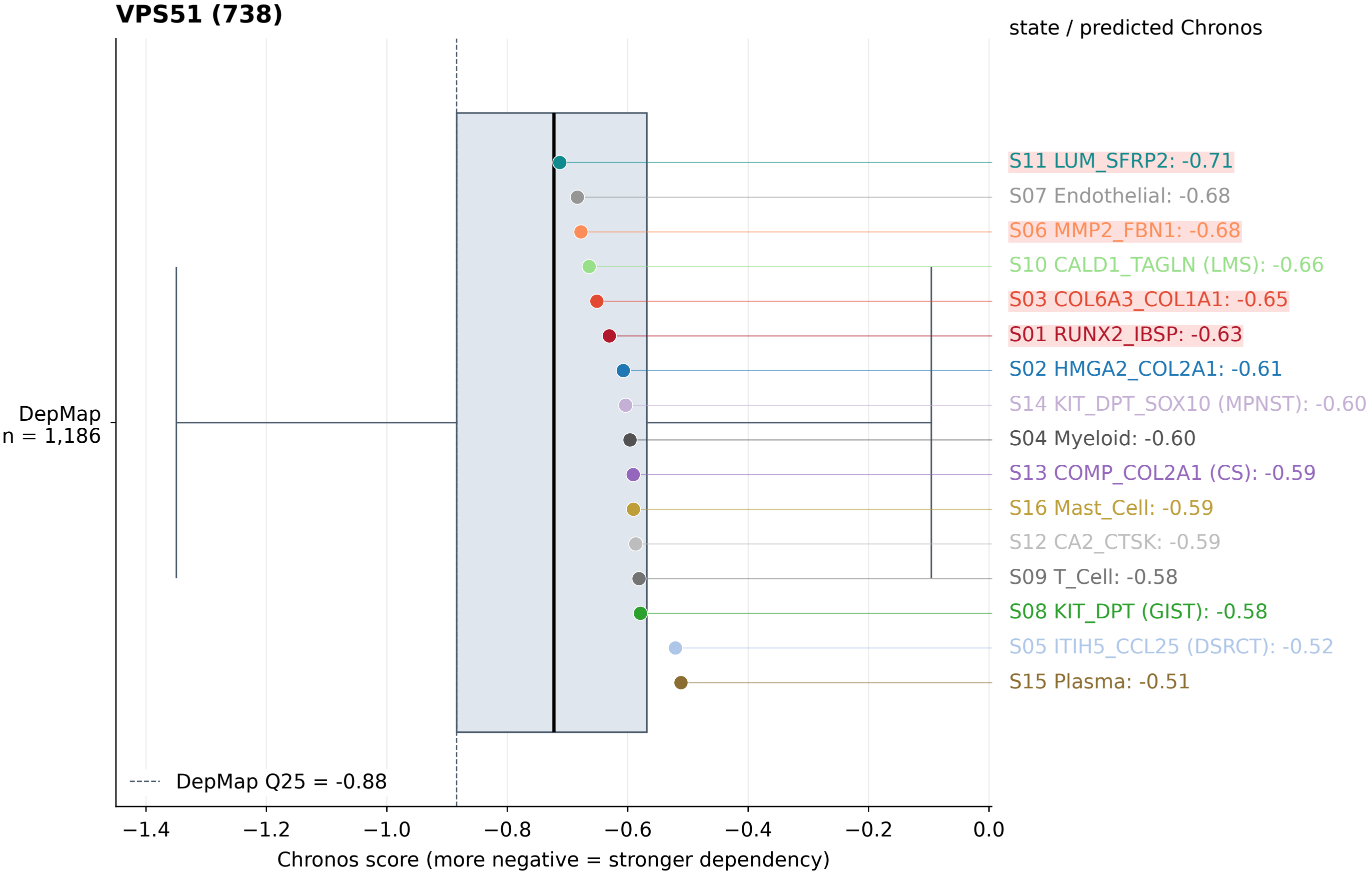

VPS51 (738)
state / predicted Chronos
S11 LUM_SFRP2: -0.71
S07 Endothelial: -0.68
S06 MMP2_FBN1: -0.68
S10 CALD1_TAGLN (LMS): -0.66
S03 COL6A3_COL1A1: -0.65
S01 RUNX2_IBSP: -0.63
S02 HMGA2_COL2A1: -0.61
S14 KIT_DPT_SOX10 (MPNST): -0.60
S04 Myeloid: -0.60
S13 COMP_COL2A1 (CS): -0.59
S16 Mast_Cell: -0.59
S12 CA2_CTSK: -0.59
S09 T_Cell: -0.58
S08 KIT_DPT (GIST): -0.58
S05 ITIH5_CCL25 (DSRCT): -0.52
S15 Plasma: -0.51
DepMap
n = 1,186
DepMap Q25 = -0.88
−1.4 −1.2 −1.0 −0.8 −0.6 −0.4 −0.2 0.0
Chronos score (more negative = stronger dependency)

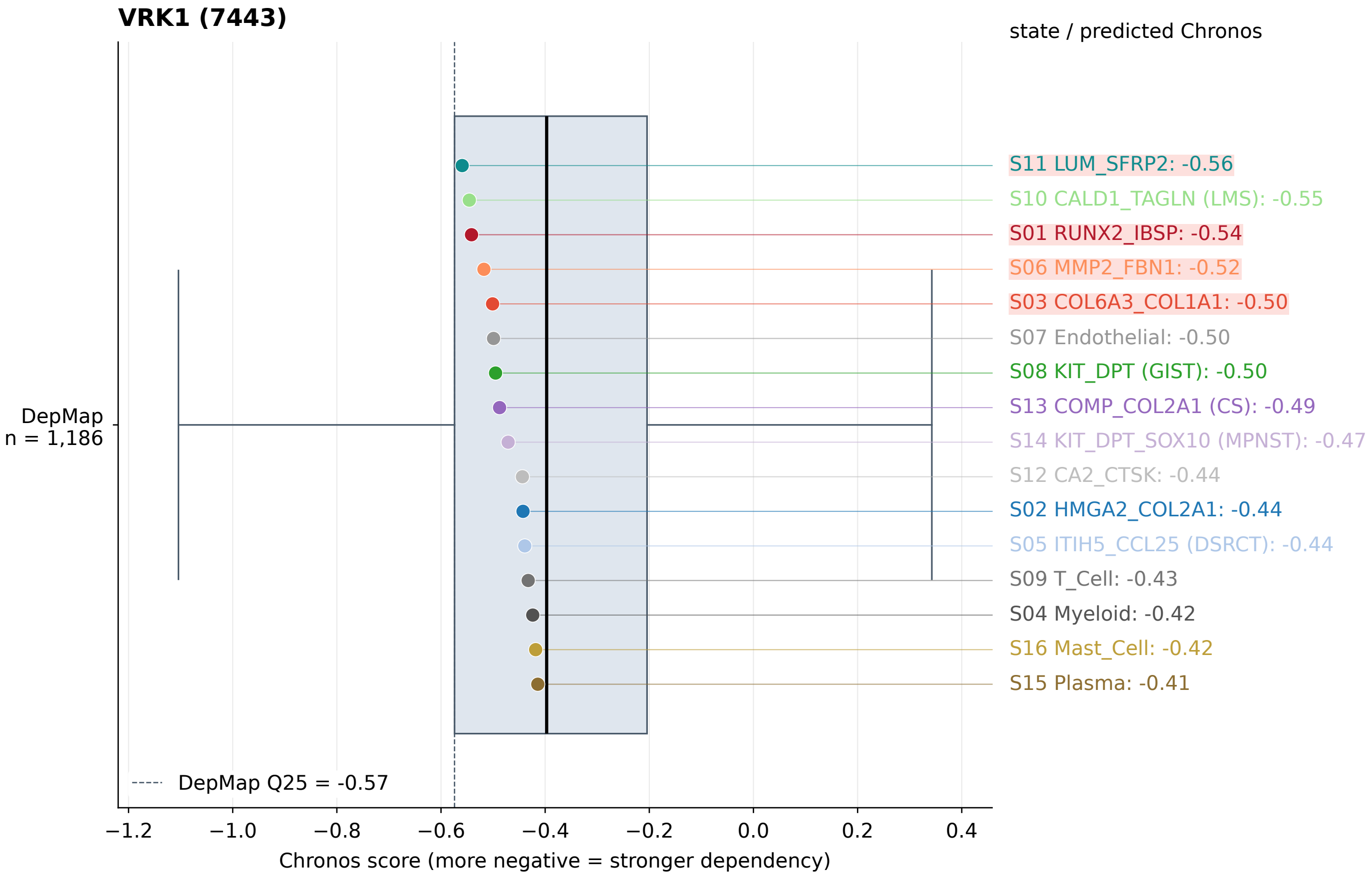

VRK1 (7443)
state / predicted Chronos
S11 LUM_SFRP2: -0.56
S10 CALD1_TAGLN (LMS): -0.55
S01 RUNX2_IBSP: -0.54
S06 MMP2_FBN1: -0.52
S03 COL6A3_COL1A1: -0.50
S07 Endothelial: -0.50
S08 KIT_DPT (GIST): -0.50
S13 COMP_COL2A1 (CS): -0.49
S14 KIT_DPT_SOX10 (MPNST): -0.47
S12 CA2_CTSK: -0.44
S02 HMGA2_COL2A1: -0.44
S05 ITIH5_CCL25 (DSRCT): -0.44
S09 T_Cell: -0.43
S04 Myeloid: -0.42
S16 Mast_Cell: -0.42
S15 Plasma: -0.41
DepMap
n = 1,186
DepMap Q25 = -0.57
−1.2 −1.0 −0.8 −0.6 −0.4 −0.2 0.0 0.2 0.4
Chronos score (more negative = stronger dependency)

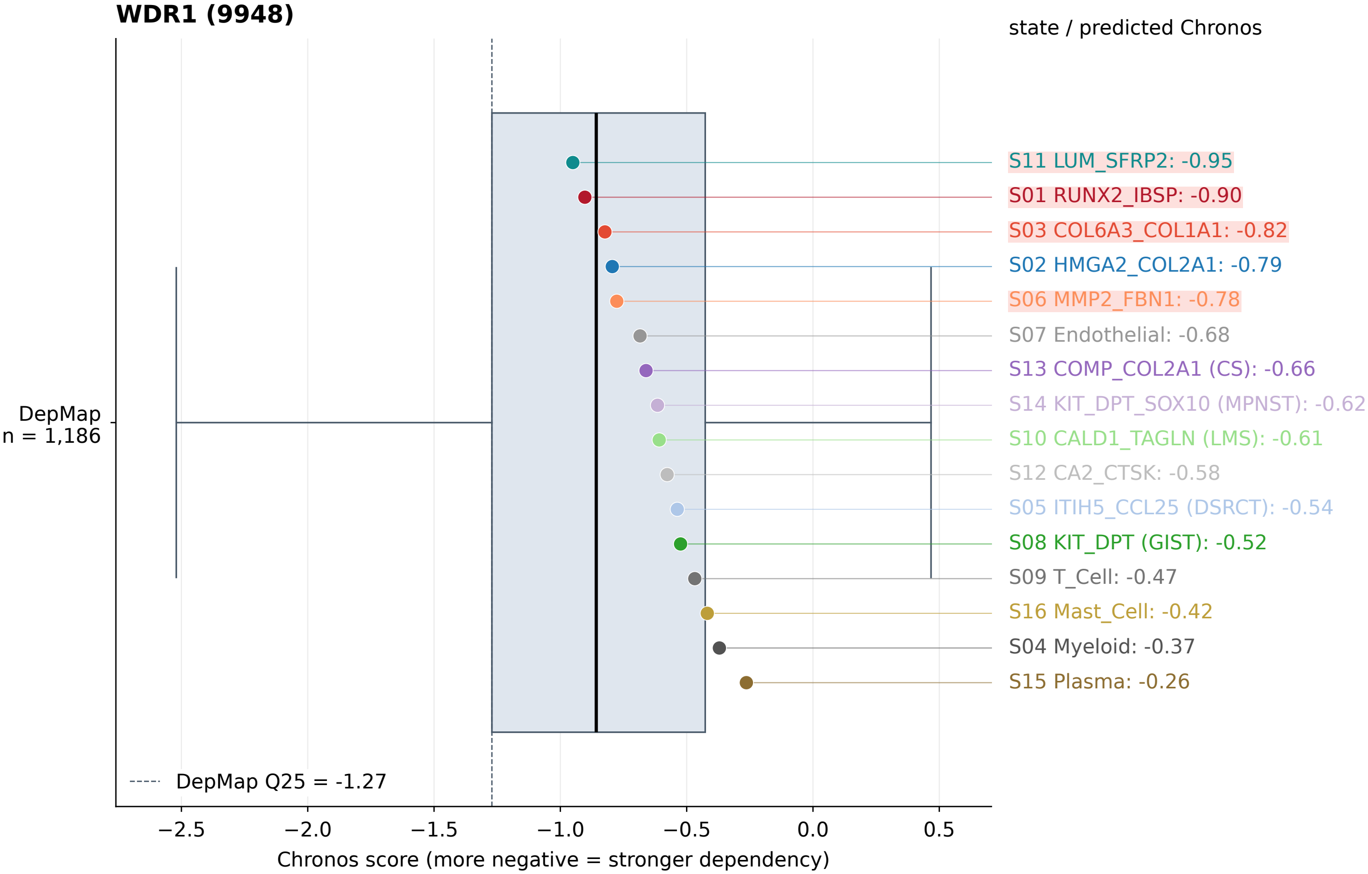

WDR1 (9948)
state / predicted Chronos
S11 LUM_SFRP2: -0.95
S01 RUNX2_IBSP: -0.90
S03 COL6A3_COL1A1: -0.82
S02 HMGA2_COL2A1: -0.79
S06 MMP2_FBN1: -0.78
S07 Endothelial: -0.68
S13 COMP_COL2A1 (CS): -0.66
S14 KIT_DPT_SOX10 (MPNST): -0.62
S10 CALD1_TAGLN (LMS): -0.61
S12 CA2_CTSK: -0.58
S05 ITIH5_CCL25 (DSRCT): -0.54
S08 KIT_DPT (GIST): -0.52
S09 T_Cell: -0.47
S16 Mast_Cell: -0.42
S04 Myeloid: -0.37
S15 Plasma: -0.26
DepMap
n = 1,186
DepMap Q25 = -1.27
−2.5 −2.0 −1.5 −1.0 −0.5 0.0 0.5
Chronos score (more negative = stronger dependency)

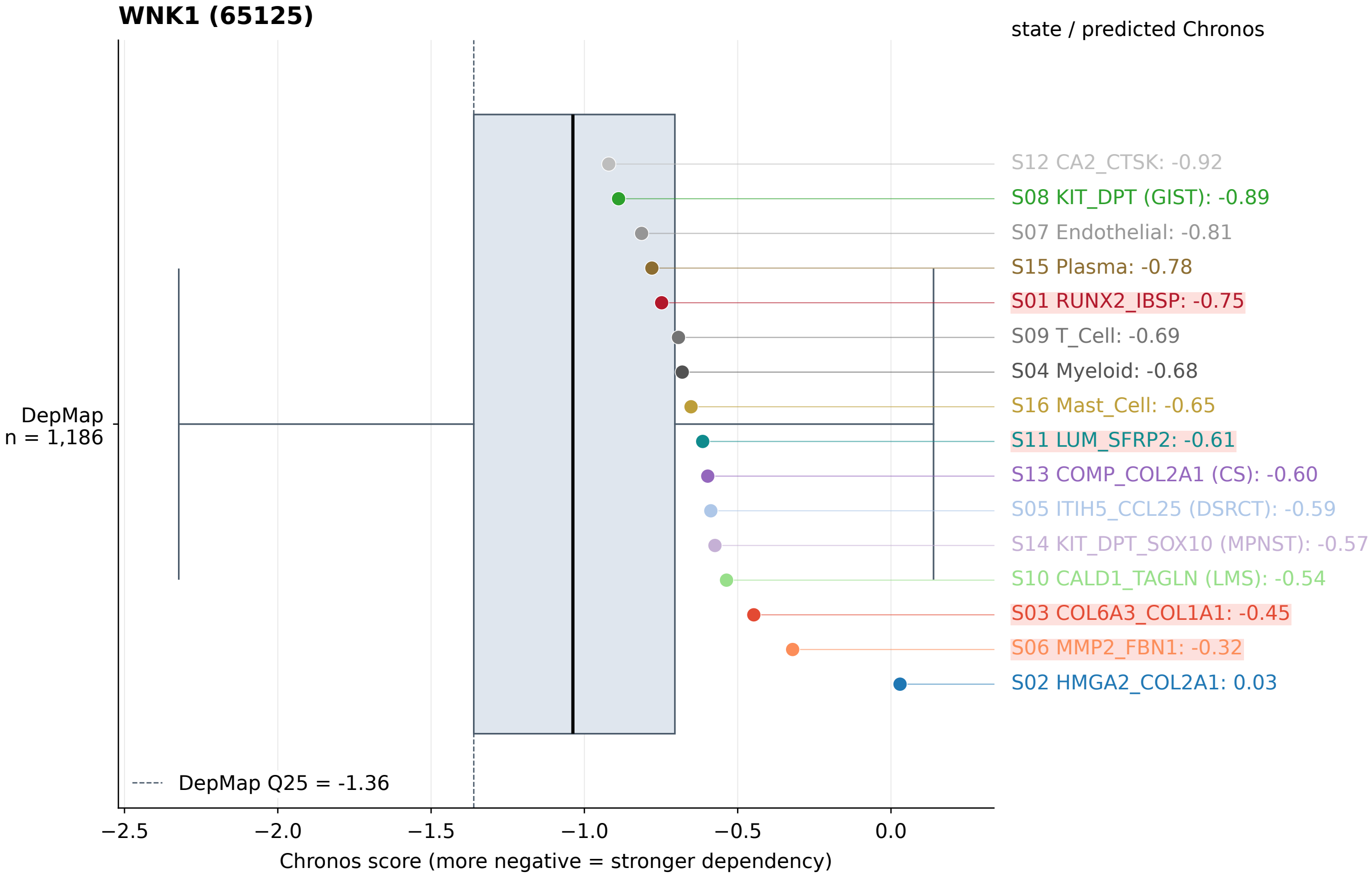

WNK1 (65125)
state / predicted Chronos
S12 CA2_CTSK: -0.92
S08 KIT_DPT (GIST): -0.89
S07 Endothelial: -0.81
S15 Plasma: -0.78
S01 RUNX2_IBSP: -0.75
S09 T_Cell: -0.69
S04 Myeloid: -0.68
S16 Mast_Cell: -0.65
S11 LUM_SFRP2: -0.61
S13 COMP_COL2A1 (CS): -0.60
S05 ITIH5_CCL25 (DSRCT): -0.59
S14 KIT_DPT_SOX10 (MPNST): -0.57
S10 CALD1_TAGLN (LMS): -0.54
S03 COL6A3_COL1A1: -0.45
S06 MMP2_FBN1: -0.32
S02 HMGA2_COL2A1: 0.03
DepMap
n = 1,186
DepMap Q25 = -1.36
−2.5
−2.0
−1.5
−1.0
−0.5
0.0
Chronos score (more negative = stronger dependency)

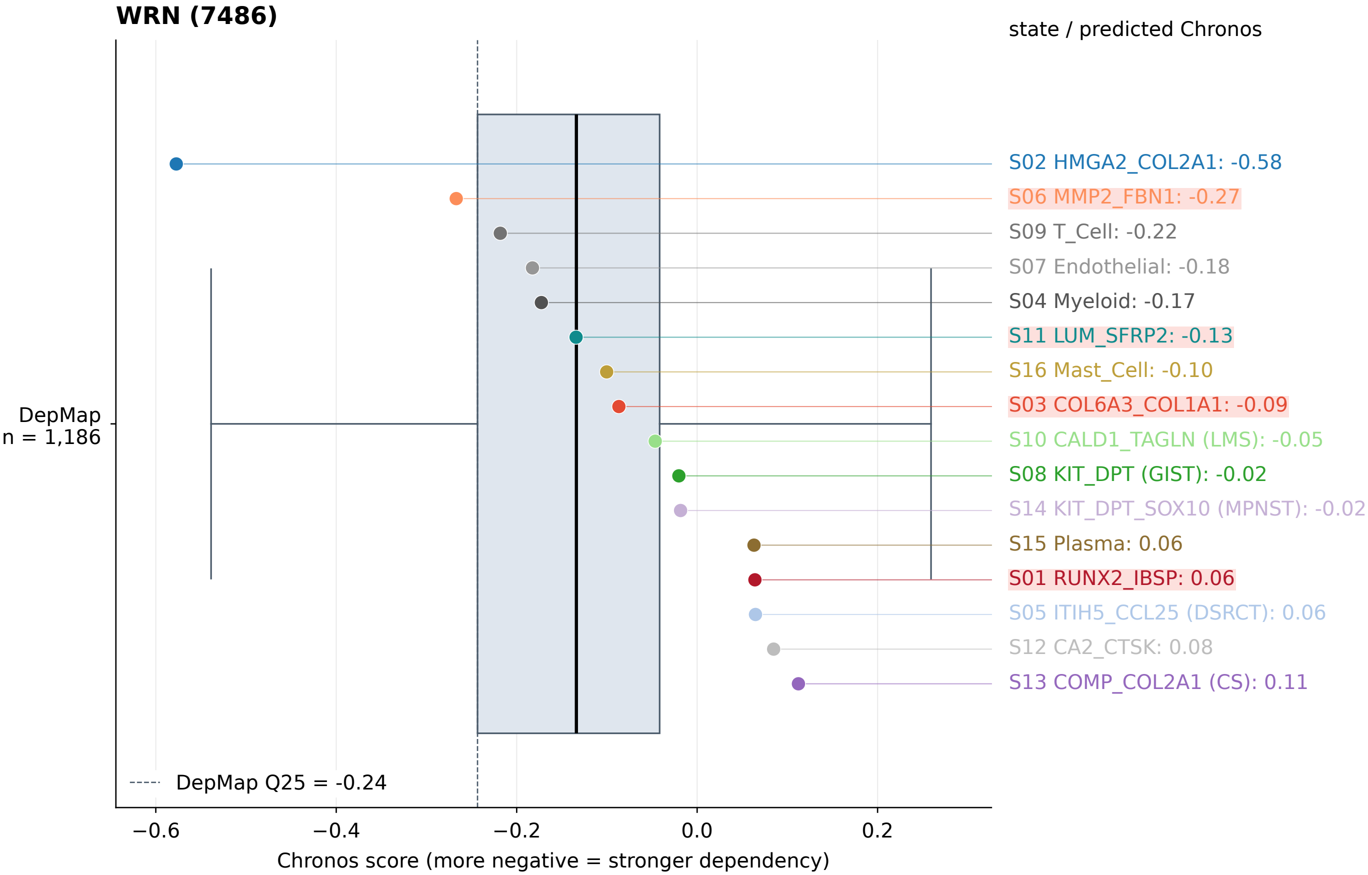

WRN (7486)
state / predicted Chronos
S02 HMGA2_COL2A1: -0.58
S06 MMP2_FBN1: -0.27
S09 T_Cell: -0.22
S07 Endothelial: -0.18
S04 Myeloid: -0.17
S11 LUM_SFRP2: -0.13
S16 Mast_Cell: -0.10
S03 COL6A3_COL1A1: -0.09
S10 CALD1_TAGLN (LMS): -0.05
S08 KIT_DPT (GIST): -0.02
S14 KIT_DPT_SOX10 (MPNST): -0.02
S15 Plasma: 0.06
S01 RUNX2_IBSP: 0.06
S05 ITIH5_CCL25 (DSRCT): 0.06
S12 CA2_CTSK: 0.08
S13 COMP_COL2A1 (CS): 0.11
DepMap
n = 1,186
DepMap Q25 = -0.24
−0.6
−0.4
−0.2
0.0
0.2
Chronos score (more negative = stronger dependency)

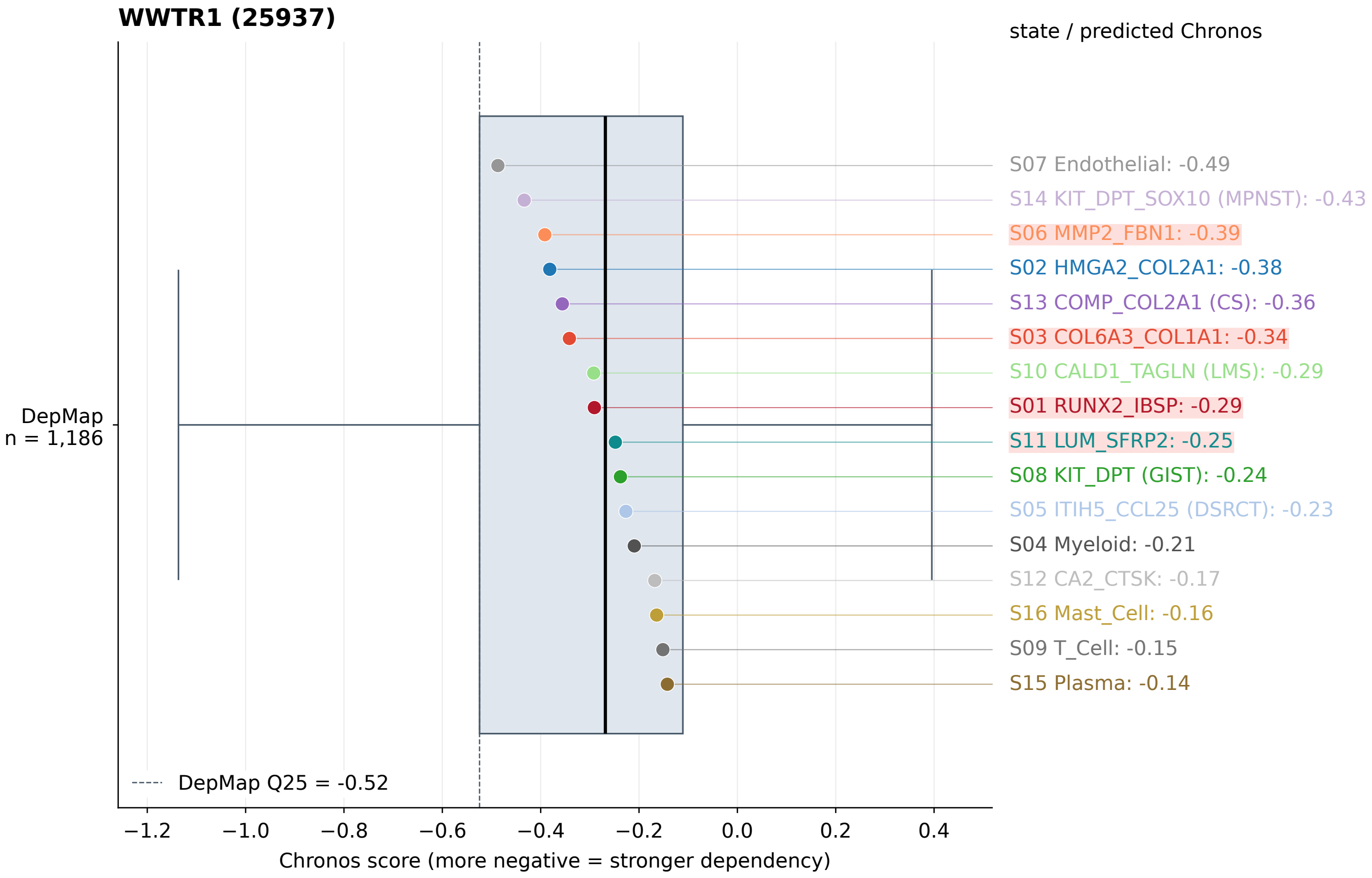

WWTR1 (25937)
state / predicted Chronos
S07 Endothelial: -0.49
S14 KIT_DPT_SOX10 (MPNST): -0.43
S06 MMP2_FBN1: -0.39
S02 HMGA2_COL2A1: -0.38
S13 COMP_COL2A1 (CS): -0.36
S03 COL6A3_COL1A1: -0.34
S10 CALD1_TAGLN (LMS): -0.29
S01 RUNX2_IBSP: -0.29
S11 LUM_SFRP2: -0.25
S08 KIT_DPT (GIST): -0.24
S05 ITIH5_CCL25 (DSRCT): -0.23
S04 Myeloid: -0.21
S12 CA2_CTSK: -0.17
S16 Mast_Cell: -0.16
S09 T_Cell: -0.15
S15 Plasma: -0.14
DepMap
n = 1,186
DepMap Q25 = -0.52
−1.2 −1.0 −0.8 −0.6 −0.4 −0.2 0.0 0.2 0.4
Chronos score (more negative = stronger dependency)

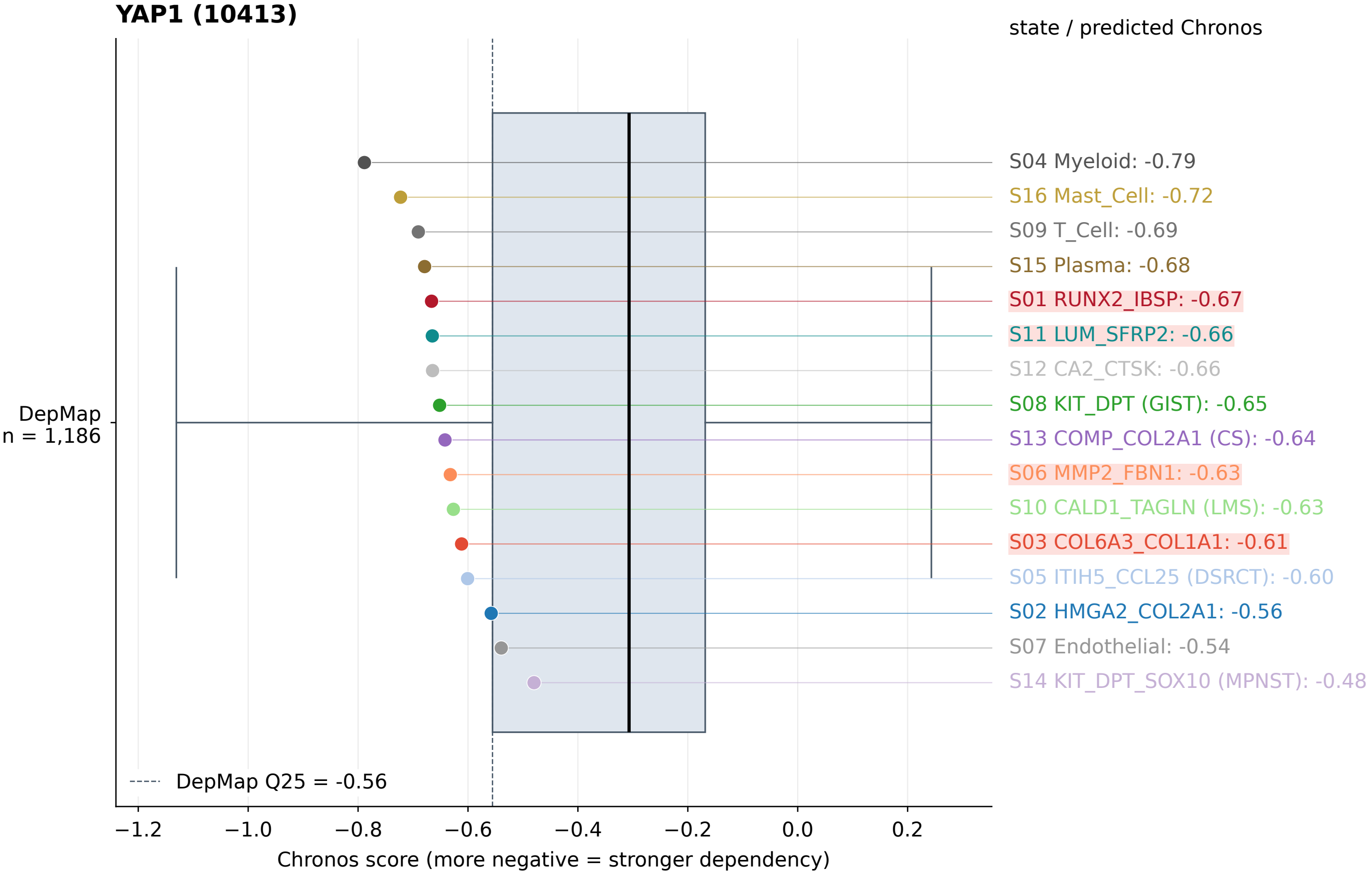

YAP1 (10413)
state / predicted Chronos
S04 Myeloid: -0.79
S16 Mast_Cell: -0.72
S09 T_Cell: -0.69
S15 Plasma: -0.68
S01 RUNX2_IBSP: -0.67
S11 LUM_SFRP2: -0.66
S12 CA2_CTSK: -0.66
S08 KIT_DPT (GIST): -0.65
S13 COMP_COL2A1 (CS): -0.64
S06 MMP2_FBN1: -0.63
S10 CALD1_TAGLN (LMS): -0.63
S03 COL6A3_COL1A1: -0.61
S05 ITIH5_CCL25 (DSRCT): -0.60
S02 HMGA2_COL2A1: -0.56
S07 Endothelial: -0.54
S14 KIT_DPT_SOX10 (MPNST): -0.48
DepMap
n = 1,186
DepMap Q25 = -0.56
−1.2
−1.0
−0.8
−0.6
−0.4
−0.2
0.0
0.2
Chronos score (more negative = stronger dependency)

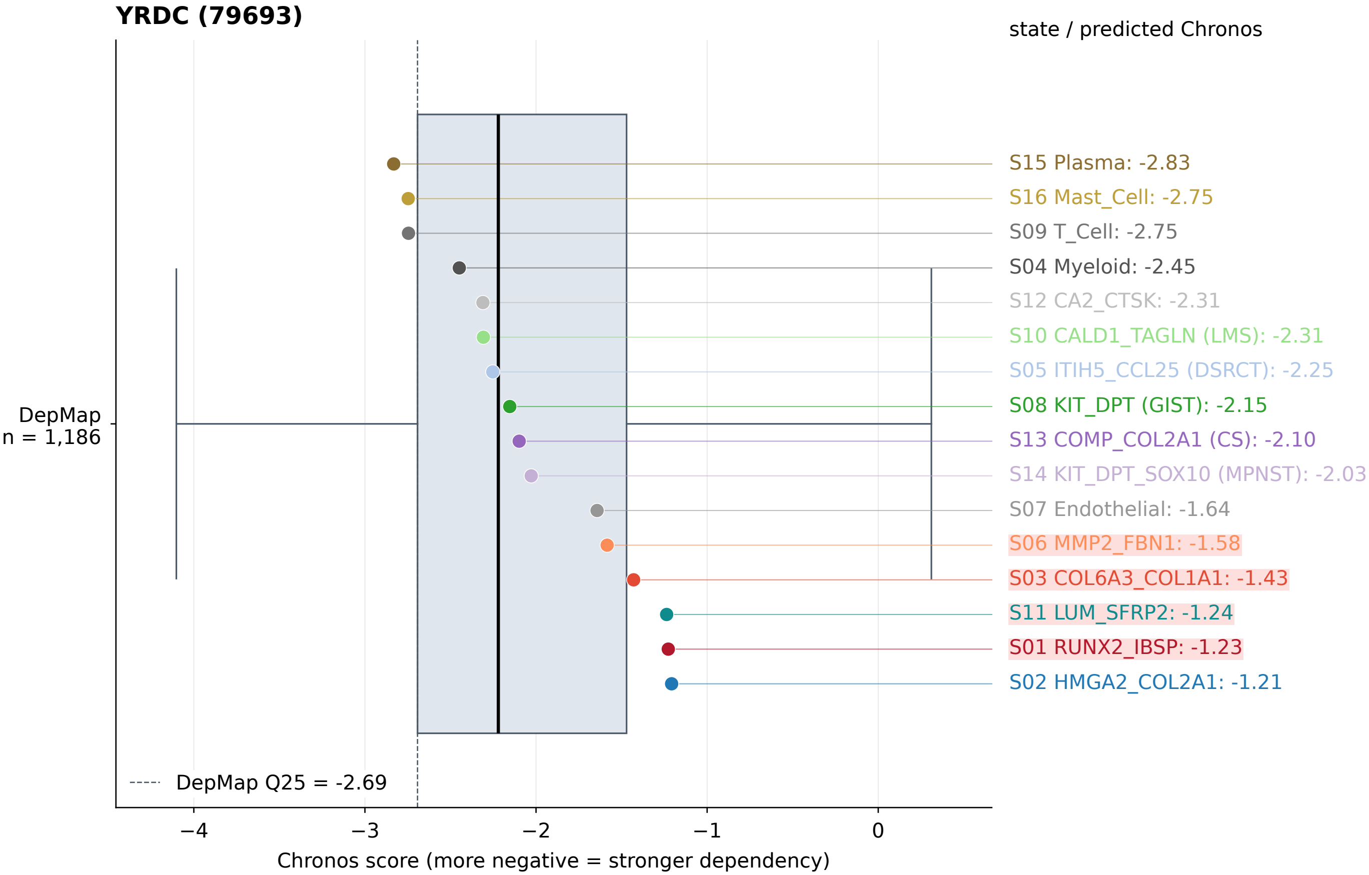

YRDC (79693)
state / predicted Chronos
S15 Plasma: -2.83
S16 Mast_Cell: -2.75
S09 T_Cell: -2.75
S04 Myeloid: -2.45
S12 CA2_CTSK: -2.31
S10 CALD1_TAGLN (LMS): -2.31
S05 ITIH5_CCL25 (DSRCT): -2.25
S08 KIT_DPT (GIST): -2.15
S13 COMP_COL2A1 (CS): -2.10
S14 KIT_DPT_SOX10 (MPNST): -2.03
S07 Endothelial: -1.64
S06 MMP2_FBN1: -1.58
S03 COL6A3_COL1A1: -1.43
S11 LUM_SFRP2: -1.24
S01 RUNX2_IBSP: -1.23
S02 HMGA2_COL2A1: -1.21
DepMap
n = 1,186
DepMap Q25 = -2.69
−4
−3
−2
−1
0
Chronos score (more negative = stronger dependency)

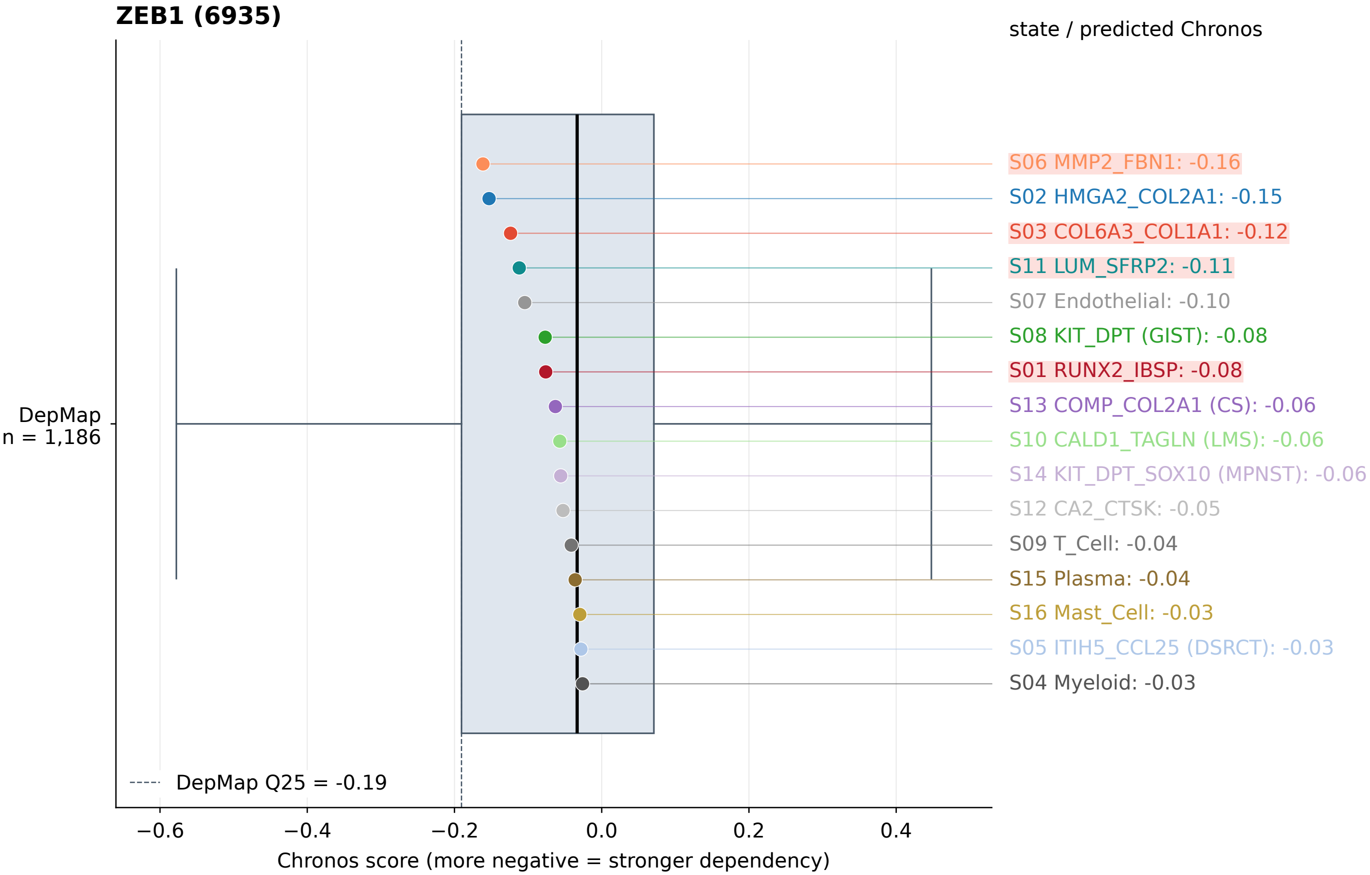

ZEB1 (6935)
state / predicted Chronos
S06 MMP2_FBN1: -0.16
S02 HMGA2_COL2A1: -0.15
S03 COL6A3_COL1A1: -0.12
S11 LUM_SFRP2: -0.11
S07 Endothelial: -0.10
S08 KIT_DPT (GIST): -0.08
S01 RUNX2_IBSP: -0.08
S13 COMP_COL2A1 (CS): -0.06
S10 CALD1_TAGLN (LMS): -0.06
S14 KIT_DPT_SOX10 (MPNST): -0.06
S12 CA2_CTSK: -0.05
S09 T_Cell: -0.04
S15 Plasma: -0.04
S16 Mast_Cell: -0.03
S05 ITIH5_CCL25 (DSRCT): -0.03
S04 Myeloid: -0.03
DepMap
n = 1,186
DepMap Q25 = -0.19
−0.6
−0.4
−0.2
0.0
0.2
0.4
Chronos score (more negative = stronger dependency)

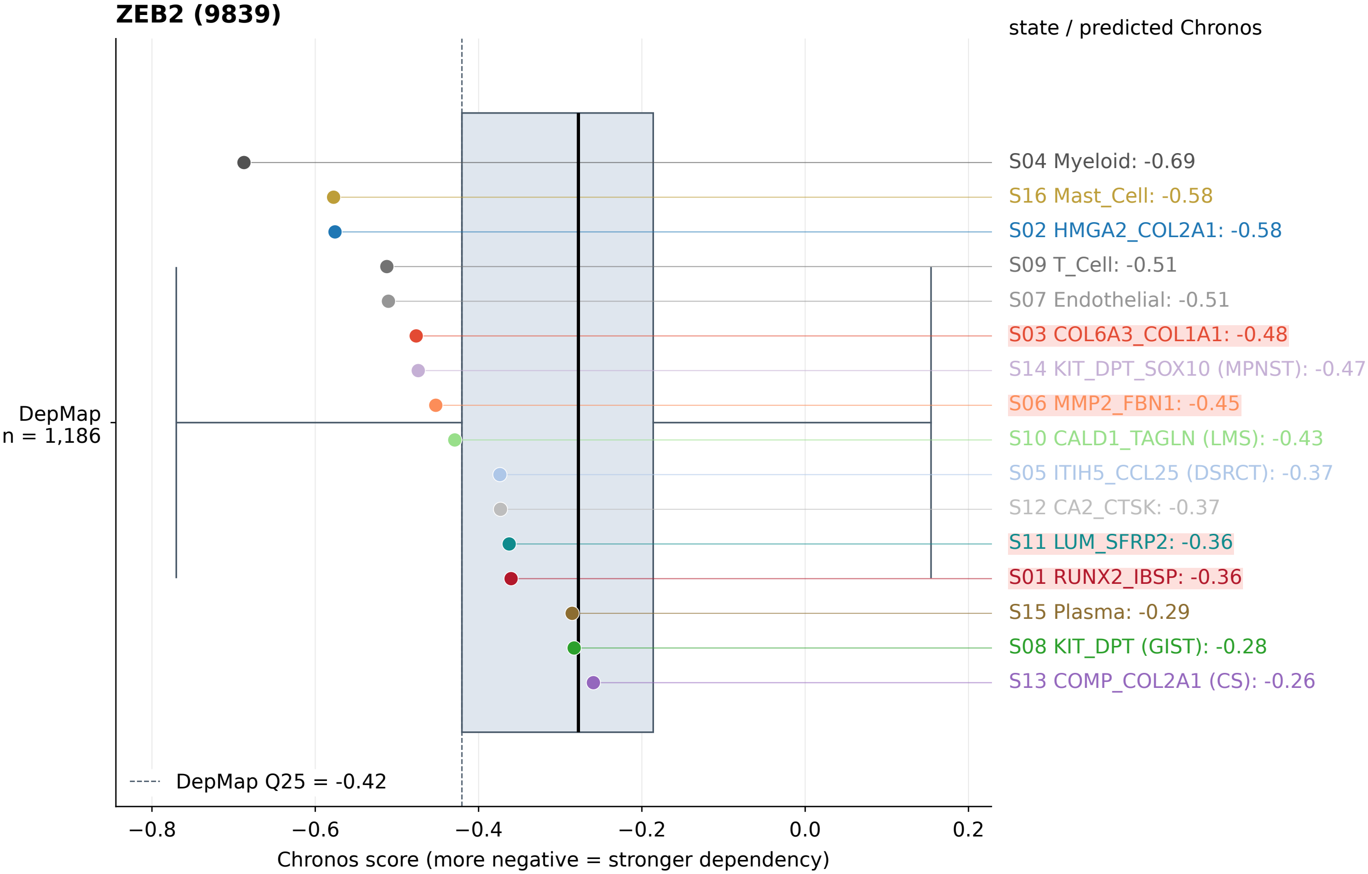

ZEB2 (9839)
state / predicted Chronos
S04 Myeloid: -0.69
S16 Mast_Cell: -0.58
S02 HMGA2_COL2A1: -0.58
S09 T_Cell: -0.51
S07 Endothelial: -0.51
S03 COL6A3_COL1A1: -0.48
S14 KIT_DPT_SOX10 (MPNST): -0.47
S06 MMP2_FBN1: -0.45
S10 CALD1_TAGLN (LMS): -0.43
S05 ITIH5_CCL25 (DSRCT): -0.37
S12 CA2_CTSK: -0.37
S11 LUM_SFRP2: -0.36
S01 RUNX2_IBSP: -0.36
S15 Plasma: -0.29
S08 KIT_DPT (GIST): -0.28
S13 COMP_COL2A1 (CS): -0.26
DepMap
n = 1,186
DepMap Q25 = -0.42
−0.8
−0.6
−0.4
−0.2
0.0
0.2
Chronos score (more negative = stronger dependency)

### ZFP36L1 (677)

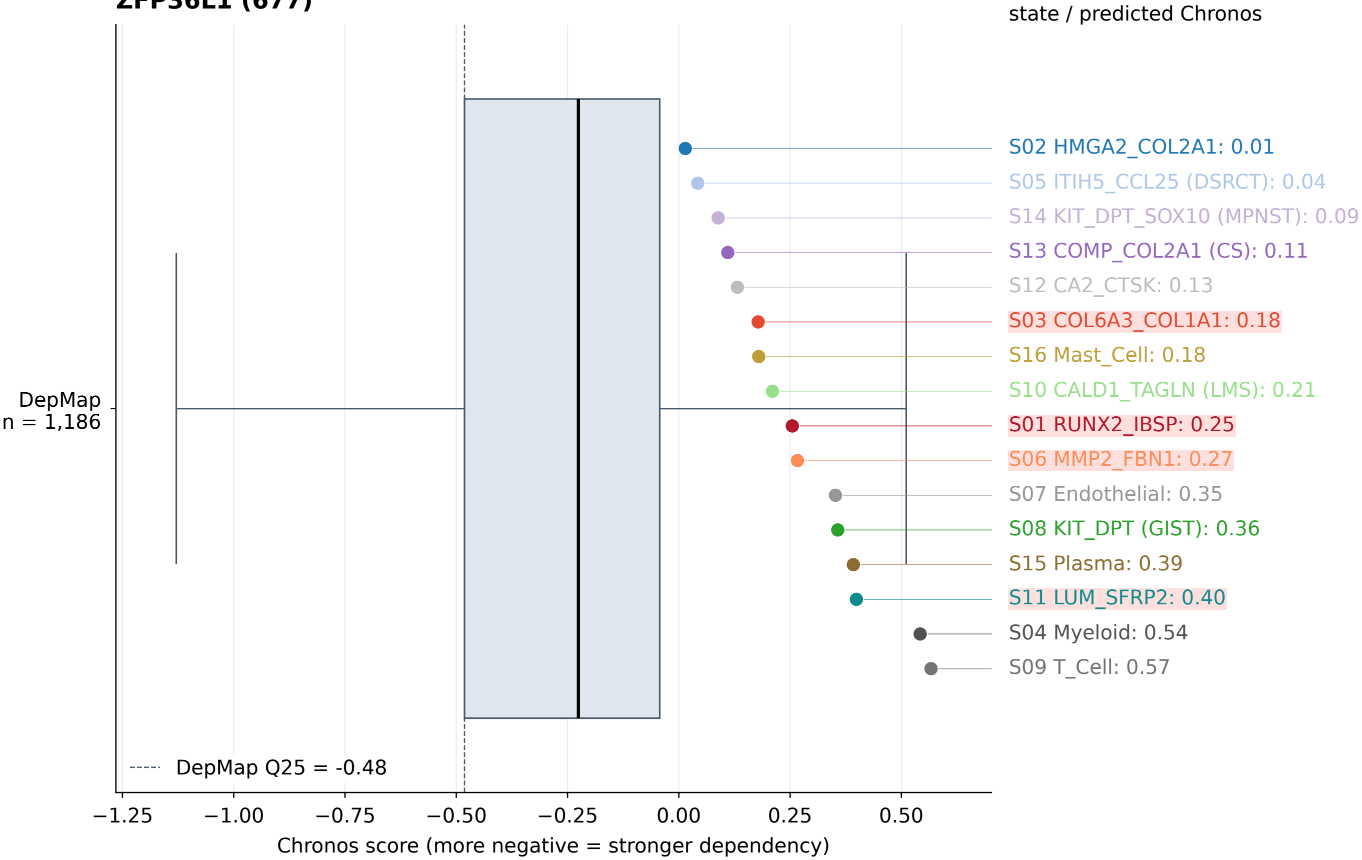

state / predicted Chronos
S02 HMGA2_COL2A1: 0.01
S05 ITIH5_CCL25 (DSRCT): 0.04
S14 KIT_DPT_SOX10 (MPNST): 0.09
S13 COMP_COL2A1 (CS): 0.11
S12 CA2_CTSK: 0.13
S03 COL6A3_COL1A1: 0.18
S16 Mast_Cell: 0.18
S10 CALD1_TAGLN (LMS): 0.21
S01 RUNX2_IBSP: 0.25
S06 MMP2_FBN1: 0.27
S07 Endothelial: 0.35
S08 KIT_DPT (GIST): 0.36
S15 Plasma: 0.39
S11 LUM_SFRP2: 0.40
S04 Myeloid: 0.54
S09 T_Cell: 0.57
DepMap
n = 1,186
DepMap Q25 = -0.48
−1.25
−1.00
−0.75
−0.50
−0.25
0.00
0.25
0.50
Chronos score (more negative = stronger dependency)

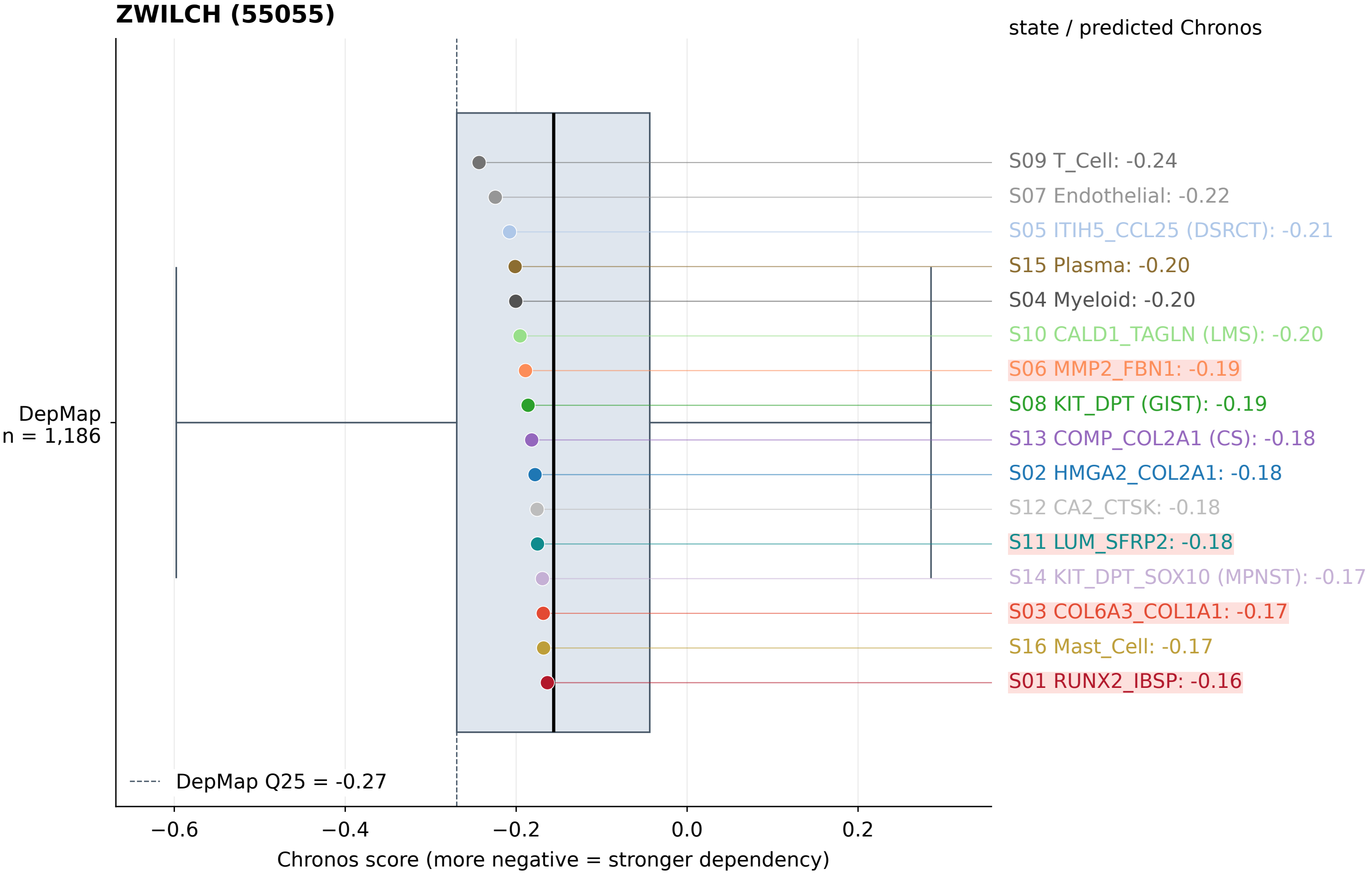

ZWILCH (55055)
state / predicted Chronos
S09 T_Cell: -0.24
S07 Endothelial: -0.22
S05 ITIH5_CCL25 (DSRCT): -0.21
S15 Plasma: -0.20
S04 Myeloid: -0.20
S10 CALD1_TAGLN (LMS): -0.20
S06 MMP2_FBN1: -0.19
S08 KIT_DPT (GIST): -0.19
S13 COMP_COL2A1 (CS): -0.18
S02 HMGA2_COL2A1: -0.18
S12 CA2_CTSK: -0.18
S11 LUM_SFRP2: -0.18
S14 KIT_DPT_SOX10 (MPNST): -0.17
S03 COL6A3_COL1A1: -0.17
S16 Mast_Cell: -0.17
S01 RUNX2_IBSP: -0.16
DepMap
n = 1,186
DepMap Q25 = -0.27
−0.6
−0.4
−0.2
0.0
0.2
Chronos score (more negative = stronger dependency)
